# From Confounded Screens to Cell Dynamics: Causal Correction for Plate Effects Assisted Auditable Evaluation of Stochastic Drug-Response Predictors

**DOI:** 10.64898/2026.12.08.772441

**Authors:** Weihang Chen, Hao Li, Wenyu Li, Fuhai Li

## Abstract

AI models that predict how single cells respond to drugs are increasingly trained and benchmarked on massive pooled perturbation screens such as Tahoe-100M. There, each drug dose sits on essentially one plate, so plate and drug effects are confounded, and common evaluation practices can make a model appear more capable than it is. We present a framework for trustworthy single-cell drug-response prediction that addresses both problems. First, we identify and then denoise the plate effect with an approximate causal correction: each plate’s DMSO wells serve as a negative-control outcome and the median of its other drug wells as an instrument, so two-stage least squares estimates how far the plate’s shift reaches drug wells rather than assuming full transfer, as naive subtraction does; we also measure the instrument’s drug-signal leak. A reliability-weighted filter then shrinks the noisy control reading. Second, we model drug response as stochastic cell-population dynamics: rather than predicting a single average profile, the model evolves each cell line’s control-cell population into a predicted treated-cell distribution, combining prior drug knowledge with learned, state-dependent dynamics. In a pre-registered test on unseen plates, the correction outperforms both no correction and standard subtraction. On held-out Tahoe data, the dynamics model leads a drug-mean baseline, CPA, scGen and State on some of the metrics we compared. On drugs never seen during training, the predicted cell distributions improve on matched baselines that use the same drug information without modelling dynamics. A suite of audits, including sealed test sets, permutation controls and leakage checks, separates genuine predictive skill from evaluation artifacts, offering a blueprint for auditable AI in in-silico drug screening.

## 1 Introduction

### Why predict perturbation responses

A model that maps a perturbation (a drug or a genetic change) and a cell context to the treated cells serves several purposes. First, it can help find treatments, by ranking compounds and cell lines before a wet-lab test [28, 50]. Second, it can help find mechanisms: a response is a causal contrast (what the cells do with the perturbation minus what the same cells would do without it), and separating a perturbation’s effect from the rest of the experiment is how screens map what genes and drugs do [13, 39]. Third, a perturbed cell population is a high-dimensional stochastic system, so a model whose parts keep a physical or causal meaning can carry over to similar biophysical systems [20]. Each purpose needs the effect of the drug itself, not that of the experiment that measured it, and in a drug screen the largest experimental factor is the plate on which the cells grow.

### The plate is a confounder

Tahoe-100M profiles about 100 million cells from 50 cancer cell lines under more than a thousand drug conditions (a drug at a dose) [50]. Cells grow in the wells of a plate; each well receives one drug at one dose or only DMSO (dimethyl sulfoxide, the drugs’ solvent; such a well is a control), and every well holds a pool of all lines, told apart after sequencing. A plate carries many drugs, but a drug at a given dose sits on essentially one plate, and whatever differs between plates shifts every well of that plate. The plate is therefore a *confounder*, a common cause of which drug a well receives and of what is measured in it; its label is recorded, but what it does to the cells is not. This is a property of the plate map, the layout that assigns drugs and doses to plates and wells, not of pooled screens as such: in pooled genetic screens, cells with different perturbations share a well [13, 39]. Perturbation models, from latent arithmetic [29] to set transformers [1], see the plate at most as a covariate, a batch label or through same-plate controls.

### The DMSO control is a biased and noisy ruler

The usual fix subtracts the same plate’s DMSO wells. It assumes (i) that the plate moves a drug well exactly as far as it moves the DMSO wells and (ii) that the DMSO mean measures that move without error. We test both. For (i), we write the plate’s move of a drug well as Γ*c*_*u*_, with *c*_*u*_ the plate’s shift of the DMSO wells and Γ a *transfer* matrix, so that subtraction assumes Γ = *I*, and we estimate Γ by two-stage least squares (2SLS), with the median of the plate’s other drug wells as instrument for the noisy DMSO reading. That instrument is built from outcomes: it carries the other drugs’ effects and is tied to the row’s own drug through the plate map, so it is not a clean instrument. We therefore read 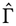 as an estimate of the plate-level bias (Γ − *I*)*c*_*u*_ that subtraction leaves, shared by all drugs, and we measure how much drug signal leaks into it. For (ii), a DMSO reading from two wells is the plate shift plus noise, and even the right Γ applied to it carries the noise along; we shrink the reading by its reliability (the share of its variance that is plate shift) with an empirical-Bayes filter before applying 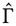, which we call *identify-then-denoise*.

### How a correction is checked

We score corrections on *plate pairs*: the same drug at the same dose in the same line on two plates. If the drug acts alike on both plates, its effect cancels in the difference of the two wells, which leaves a plate difference plus noise: a truth that needs no model of the correction. Pairs on the same plate are not independent, so we also check every comparison by leaving out one plate at a time. To keep the tests honest, each decision rule was written down and frozen before its data were read (*pre-registered*), the validation rows were locked away during development (*sealed*) and the test rows were scored only once. A second screen, L1000 [45], repeats the test, including one on lines chosen before their results were computed.

### Predicting the treated cells as dynamics

Cells respond to a drug unevenly, and a treated population is the stochastic system of the third purpose above, so we predict its distribution: a stochastic differential equation (SDE, Eq. (16)) carries each DMSO cell of the same line and plate to the read-out, with a fixed annealed noise term (an Ornstein–Uhlenbeck reference process and learned noise terms are exploratory variants; App. T). Its drift is a linear skeleton (drug and line effects plus the transfer correction of the raw, not denoised, reading) and a network fitted by bridge matching [44, 46], maximum mean discrepancy and energy distance. The starting cells and the skeleton carry the additive plate shift, so the network fits the drug’s response and any non-additive plate effect.

### Contributions

- **Plate-level bias correction with a measured leak**. The same drug at the same dose in the same line reads differently on two plates, and subtracting the plate’s DMSO wells does not reliably remove the difference. Subtraction, like plate normalisation and batch correction, assumes the plate moves drug wells exactly as far as DMSO wells (Γ = *I*); we estimate this transfer from the data (point estimates below one, not resolved at the plate level) and measure how much drug signal leaks into our instrument. A proposition says how much to shrink the noisy control reading and when subtraction beats no correction (Sec. 3).
- **An evaluation that needs no correction model**. The same drug at the same dose in the same line, measured on two plates, gives a difference in which the drug cancels and only the plate difference and noise remain; any correction can be scored against it. On new Tahoe plates, identify-then-denoise beats no correction as pre-registered (mostly on one compound); for plain DMSO subtraction the data do not settle the direction: it errs more than no correction under the registered summary and less under summed errors, neither significant with plates as the unit (Sec. 5.1).
- **A replication on a second screen**. On L1000, every correction beats no correction on the lines chosen in advance, and identify-then-denoise and subtraction differ only negligibly; our pre-registered rule, which used the test of Γ = *I* and the reliability to predict which of the two each line needs, was not confirmed there (Sec. 5.3).
- **A stochastic model of drug response**. The model carries each line’s DMSO cells to a predicted treated-cell distribution. On the sealed test it has a higher full-profile correlation than the drug-mean baseline (a score that also rewards the plate) and a lower drug-specific score; a separable variant registered in advance scored below both on the drug-specific score (Sec. 5.4).
- **Audit: a traceable protocol**. Pre-registration, a seal, a look ledger and a build that fails on any untraced number make every result traceable to stored files.

## 2 Related Work

### Perturbation models

scGen, CPA, chemCPA and SAMS-VAE shift or disentangle perturbations in a latent space [7, 22, 28, 29]; CellOT and CellFlow learn transport maps and flows [9, 25]; State maps control-cell sets to perturbed-cell sets [1]; GEARS uses a graph of gene relations [41]. Linear models match them on several benchmarks [2], and response metrics are largely driven by variation shared across perturbations [47, 49], which is why we also score the drug-specific part of a prediction. Population dynamics have been learned with neural SDEs, optimal transport and Schrödinger bridges [27, 42, 44, 46]; from a single snapshot the drift is not identified [48].

### Plate and batch correction

High-throughput screens are normalised plate by plate: sample-based normalisation subtracts the plate median of the sample wells, and B-scores also remove row and column trends [8, 33]; both degrade when many wells carry an effect [36], and controls at the plate edge carry edge effects [30]. Image-based profiling normalises against control wells or all wells of a plate [6, 10], and L1000 profiles are normalised per plate [45]. ComBat removes each batch’s per-gene shift and scale and shrinks these estimates by empirical Bayes [23]; RUV regresses out unwanted factors estimated from control measurements, in RUV-III also from technical replicates [19, 35]; CINEMA-OT separates confounding variation before matching treated to control cells [14]. These methods give control and treated samples the same loading on the plate factor, that is, Γ = *I*; a transfer Γ ≠ *I* is an interaction between sample type and plate factor that they do not model.

### Instruments, measurement error and shrinkage

An instrument recovers the slope that a noisy regressor attenuates, whereas prediction from a new noisy reading wants the attenuated slope (structural estimation versus regression calibration) [12, 18]. Using other observations hit by the same shock as instrument for that shock is the Hausman-type instrument of econometrics [21], leaving the row’s own drug out follows the jackknife instrument [4], and the Anderson–Rubin statistic with a wild cluster bootstrap gives inference robust to weak instruments and few clusters [3, 11, 32]. Effects can also be identified from a pair of measured stand-ins of a hidden confounder [34, 43], but one stand-in must reach the outcome only through the confounder; ours does not (Sec. 3), and App. E relates our estimator to that literature. Empirical Bayes replaces noisy means by posterior means [16, 17, 40]; with Gaussian signal and noise this is the matrix Wiener filter used below.

### Evaluation practice

Pre-registration [37], blind analysis [26, 31], the reusable holdout [15], internal audits [38] and leakage audits [24] are established, and replicate-based scoring is standard in screening [33, 36]. We join them and score on the repeats of a drug and line across plates that the plate map creates incidentally.

## 3 Setup and Plate-Level Bias Correction

### Data and notation

A screen has plates *p*, wells and cell lines *l*. Every well holds the same pool of lines and receives either one drug *d* (a compound at one dose) or DMSO. A *row r* is one line in one drug well (a row of our data table, not of the plate), with drug *d* (*r*), line *l* (*r*) and plate *p* (*r*). A *unit u* = (*l, p*) is one line on one plate. All rows of a unit share its plate’s DMSO wells: on Tahoe, two wells at the same positions on every plate except plate 13. A *plate pair* is the same drug dose in the same line on two plates *a* and *b* (rows *r*_*a*_, *r*_*b*_, units *a, b*). Each cell is a vector of log-normalised expression over *G* = 2,000 genes. A row’s *outcome Y*_*r*_ is the mean over its cells, capped at a fixed number per well and line (App. C). The unit’s *DMSO reading W*_*u*_ is the mean over the line’s cells in the unit’s DMSO wells. It is a negative-control outcome: the plate moves it, but no drug reaches it. *m*_*l*_ is the line’s mean DMSO profile over all plates. A hash of (drug, line), fixed before any expression was read, puts each row in the training, validation or test set [5]. The plate correction uses training rows only. To reduce noise we work in the *K* = 20 leading principal components of the line-centred training outcomes, the columns of *V* ∈ ℝ^*G* ×*K*^. From here on, a vector *y* means its projection *V* ^⊤^*y*; gene-level vectors appear only where *V* is written out and in correlations across genes (Eq. (17)).

### A minimal model

We write

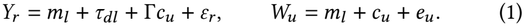

Here *τ*_*dl*_ is the effect of drug *d* in line *l*, the quantity we want to estimate. *c*_*u*_ is the *plate state*: how far plate *p* shifts line *l* ‘s DMSO profile away from *m*_*l*_. It is not observed, and it can differ between lines on the same plate. Γ is the *transfer*, a *K* × *K* matrix: a drug well of the unit is shifted by Γ*c*_*u*_. Γ = *I* means that drug wells move exactly as far as DMSO wells; Γ = *ρI* with *ρ <* 1 means that they move less. Γ can differ from *I* : a drug may change how cells respond to the plate’s conditions, or the plate may act differently at the fixed DMSO position than at the drug wells (supplement, Sec. Ext. 3.1). *e*_*u*_ and *ε*_*r*_ are the noise of the DMSO reading and of the drug well. DMSO subtraction then gives

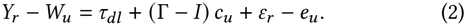

Subtraction assumes (i) full transfer, Γ = *I*, and (ii) an exact reading, *e*_*u*_ = 0. If (i) fails, subtraction leaves the *plate-level bias* (Γ − *I*)*c*_*u*_. If (ii) fails, the reading noise *e*_*u*_ enters every corrected row of the unit. The model is linear on purpose, so that each assumption is a separate term that we can test.

### Why the plate confounds the drug

Every line sits in every well, so drug assignment does not depend on the line, *P* (*d* | *p, l*) = *P* (*d* | *p*). But the plate map decides which drugs a plate receives, and almost every drug dose sits on a single plate. So the plate state lies on the back-door path *d* ← *p* → *c*_*u*_ → *Y*_*r*_, a non-causal path through the common cause *p* (Fig. 1). Over random plate maps the plate shift would average out; given the realised map, each drug meets one draw of *c*_*u*_, a fixed bias for that drug (App. F). The textbook fix, adjusting for the recorded plate label, needs each drug on several plates (overlap). For a drug on a single plate, its own wells cannot separate its effect from its plate’s, even with unlimited cells. But the DMSO wells measure each plate’s state, with noise. What is unknown is how far that state reaches the drug wells. We assume one such transfer Γ for all drugs, estimated from all of them.

**Figure 1:**
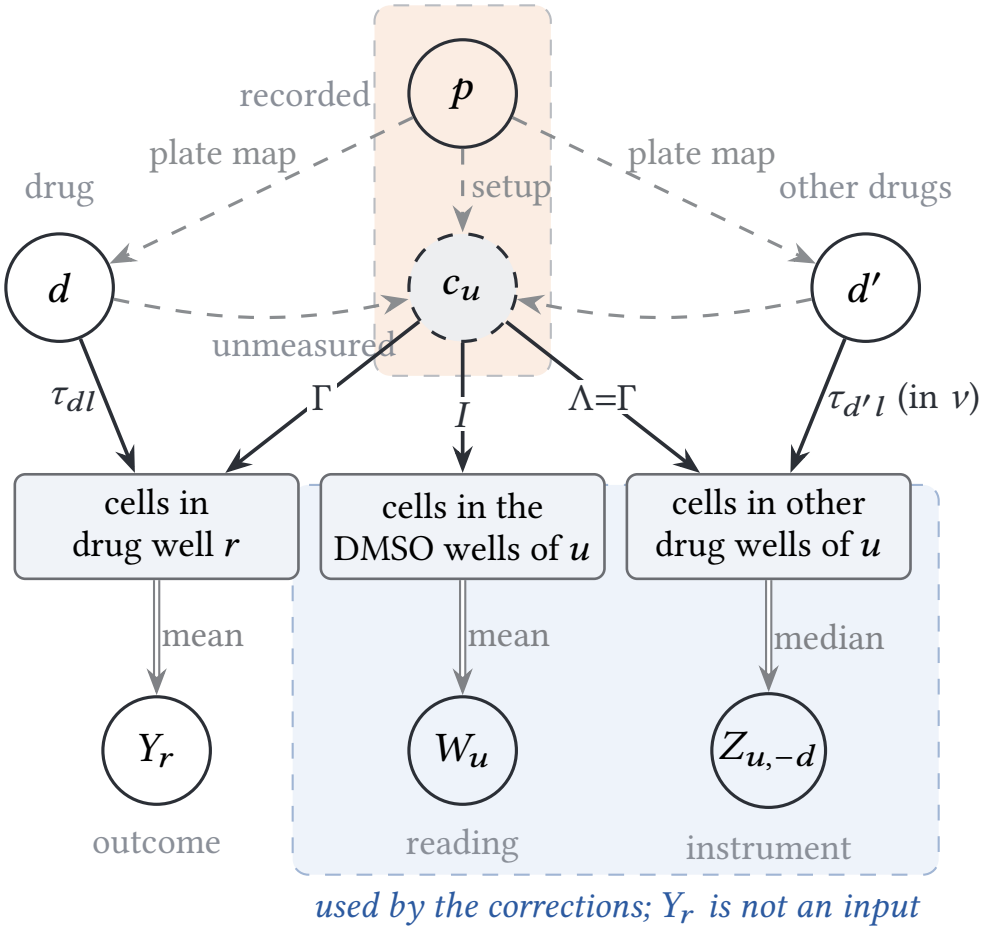
The screen as a causal graph. The plate level *U* holds the recorded plate label *p* and the unmeasured plate state *c*_*u*_. The plate map puts the row’s drug *d* and the unit’s other drugs *d*^′^ on the same plate. Double arrows are summaries (mean or median). The instrument *Z*_*u*,−*d*_ is linked to *d* not only through *c*_*u*_ but also through the other drugs (*d* ← *p* → *d*^′^): this is the leak measured in Sec. 5.2. Dotted: well positions, which differ between the wells of a unit and are not part of *U*. Edge labels: coefficients of Eq. (1) and of *Z*_*u*,−*d*_ = Λ*c*_*u*_ + *ν*_*u*,−*d*_ (Sec. 3).

### The instrument

To estimate Γ, we use the line-centred reading *w*_*u*_ = *W*_*u*_ −*m*_*l*_ = *c*_*u*_ + *e*_*u*_ and write the shift of a row from its control as

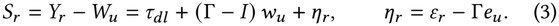

Regressing *S*_*r*_ on *w*_*u*_ by least squares would be biased. Both *w*_*u*_ and the error *η*_*r*_ contain the noise *e*_*u*_, so the implied Γ is pulled toward zero. This is regression dilution, as with any noisy regressor. An *instrument* removes this bias: a variable that moves with the plate state but not with the reading noise. For a row of drug *d* we use the median of the unit’s other drug wells,

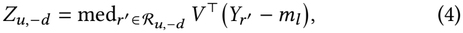

taken separately in each component over ℛ_*u*,−*d*_, the unit’s training rows of other drugs. Because these rows share the unit, *Z* moves with *c*_*u*_. Using only other drugs keeps the row’s own effect and noise out of *Z*. Centring at *m*_*l*_, never at *W*_*u*_, keeps *e*_*u*_ out. The median keeps a single strong drug from dominating. Every such row carries Γ*c*_*u*_, so their median does too: *Z*_*u*,−*d*_ = Γ*c*_*u*_ + *ν*_*u*,−*d*_, the edge Λ = Γ of Fig. 1. So the instrument picks up the plate state with the same transfer as a drug well. The remainder *ν*_*u*,−*d*_ is the median, over those rows, of drug effect plus noise (App. A.1).

### Estimating the transfer

Stack the *n* training rows into matrices 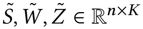; the tilde means that each column is centred within its line. The two-stage least squares (2SLS) estimate, with *Z* as the instrument for the reading, is

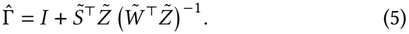

The first stage predicts the reading from the instrument, keeping only the part that moves with *c*_*u*_. The second stage regresses the shift on that prediction, so the reading noise drops out. As the number of independent plates grows, 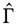 converges to Γ, given one transfer for all drugs and three conditions (App. F). Each concerns a covariance across a line’s training rows:

(M1) 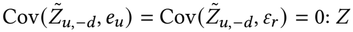 is uncorrelated with the noise of the row’s well and reading, as it uses other wells and is centred at *m*_*l*_. Fails if wells exchange material.

(M2) 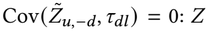 is uncorrelated with the row’s own drug effect, which lets one equation pool all drugs. Can fail if a plate’s drugs are grouped by class or strength, as on Tahoe’s selection plates (Sec. 4; App. M).

(M3) 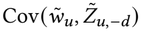 is invertible: *Z* moves with the reading in every direction (relevance). Fails if *Z* misses a direction.

Rows of a plate are not independent, so we test Γ = *I* with plates as clusters. The test uses an Anderson–Rubin-type statistic and a wild bootstrap over plates [3, 11]. To report the transfer as one number, we use Γ = *ρI*; *ρ* = 1 is full transfer, where subtraction is unbiased. Secs. 5.1–5.3 use 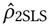, which refits Eq. (5) with Γ restricted to *ρI*.

### Why the instrument is not clean

*Z* is built from other drugs’ outcomes, so it contains their effects, *ν*, and the plate map chose those drugs together with *d* (Fig. 1). So *Z* fails *exclusion* on the graph: it can relate to the outcome through *ν*, not only through the plate state. The fit (5) has no drug terms, so the row’s own drug effect stays in its error, and 2SLS needs only that *Z* be uncorrelated with it, the weaker condition (M2). (M2) fails when *ν* and *τ*_*dl*_ move together. Without (M2), 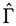 is biased; App. A.1 gives the limit. With few plates, even a chance correlation between *Z* and the drug effects can bias 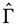. We call this drug signal in *Z* the *leak* and measure it in Sec. 5.2. A leak can bias 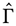 and the corrections that use it, but not the truths that score them: the plate-pair truths (Sec. 4) do not use *Z*.

### Denoising the reading

A correction sees only the noisy reading *w*_*u*_ = *c*_*u*_ + *e*_*u*_, never the plate state. Even the right Γ, applied to *w*_*u*_, carries the noise into every corrected row. So we first shrink the reading toward zero, more strongly in directions that are mostly noise. Write Σ_*c*_ = Cov(*c*_*u*_) for the covariance of the plate state and Σ_*u*_ = Cov(*e*_*u*_) for the noise covariance of unit *u*, and assume

A. The plate state and the reading noise have mean zero, E*c*_*u*_ = E*e*_*u*_ = 0, and are independent given the unit’s cell and well counts, *c*_*u*_ ⫫ *e*_*u*_. For the units *a, b* of a plate pair, the pairs (*c*_*a*_, *e*_*a*_) and (*c*_*b*_, *e*_*b*_) are independent of each other, and the noise of the pair’s drug wells is independent of both and has mean zero. (A) fails if the noise depends on the plate state beyond these counts. Under (A), Cov(*w*_*u*_) = Σ_*c*_ + Σ_*u*_ and Cov(*c*_*u*_, *w*_*u*_) = Σ_*c*_. We estimate Σ_*c*_ and Σ_*u*_ from DMSO data alone (App. A.1). Pooled over the line, 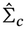 comes from the agreement of each unit’s two DMSO wells, which share the plate state. 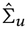 adds the sampling noise of the unit’s DMSO mean to the extra spread between DMSO wells, pooled over the line. The shrunk reading and the plate term are

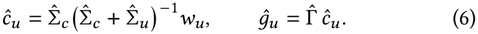

*ĉ*_*u*_ is the best linear predictor of *c*_*u*_ from *w*_*u*_ with the estimated covariances, a matrix Wiener filter. It shrinks each direction by its *reliability*, the share of that direction’s variance that is plate state.

### Identify-then-denoise

Our method estimates Γ from the training rows. It then shrinks each unit’s reading and applies 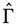, giving the unit’s plate term *ĝ*_*u*_ of Eq. (6). The corrected row is *Y*_*r*_ −*ĝ*_*u*_, and *ĝ*_*a*_ −*ĝ*_*b*_ predicts the row difference of a plate pair on plates *a* and *b*. No step uses a plate-pair truth (Sec. 4) or a held-out outcome. As one number for the shrink we use the trace reliability *R* = tr Σ_*c*_ /tr(Σ_*c*_ + Σ_*u*_). Its estimate 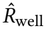 is a split-half estimate whose halves are the unit’s two DMSO wells, so differences between wells count as noise.

## 4 Evaluation Design

### Plate-pair truths

On Tahoe a drug dose sits on one plate, so within a row the plate and the drug effects are mixed. A *plate pair i*, the same drug *d* in the same line *l* on plates *a* and *b* (rows *r*_*a*_, *r*_*b*_, units *a, b*), is the exception; Eq. (1) gives

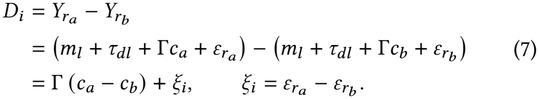

The line mean *m*_*l*_ and the drug effect *τ*_*dl*_ cancel, provided the drug acts alike on both plates; what remains is the plate difference plus the drug wells’ noise. A correction predicts it by 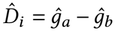, from the plates’ DMSO or other drug wells, never the pair’s own drug wells, so 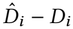 is the plate difference it leaves in the pair.

### Error and summaries

The error on pair *i* and its two summaries are

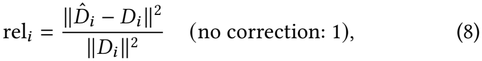

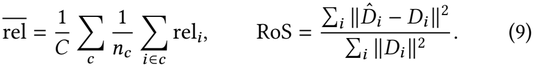

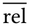 (registered) counts each cluster *c* once: drugs on the selection pairs, lines on the new plates. RoS (post hoc on Tahoe, registered on L1000) is the share of the total plate difference left; the two can differ in sign. A *contrast* is one correction’s summary minus another’s (*<* 0: the first errs less). Doses on a single plate are corrected but not scored, and a term both plates share cancels in *D*_*i*_, so the truths cannot see it.

### Pair sets

| set | plates | pairs | drugs | role |
|---|---|---|---|---|
| selection pairs | 6 | 2,250 | 56 | corrections tried, IDD chosen |
| new plates | 8 | 1,630 | 4 | frozen test, mostly Adagrasib |

*Selection pairs* are training data for model selection; 74% of them lie on plates 6 and 14, where plate 14 repeats plate 6. The new plates hold 50 lines; Adagrasib is on every plate, and its rows there had been used before, in a held-out-compound test (details: App. A.2).

### Corrections

Raw or shrunk reading difference (Eq. (6)), with transfer Γ = *I* or 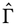:

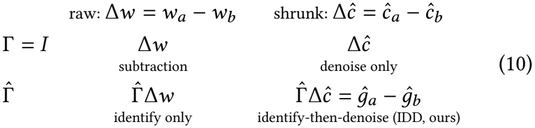

Before reading any new-plate pair we froze the estimators and registered four decisions, each a contrast 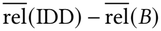(Eq. (9)) judged by its 95% interval over lines:

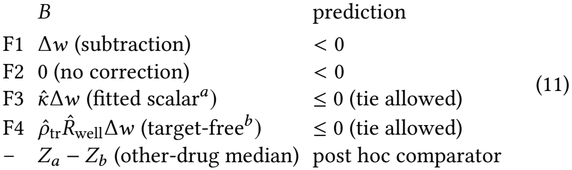

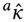 fitted on other drugs’ selection-pair truths: a supervised benchmark. 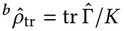; no truth used.

### Why shrink first, and the sign rule

Under (A), taking Γ as known and Σ_*u*_ as the average over the two units, the best linear predictor of *D*_*i*_ from Δ*w* is

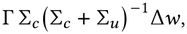

so the transfer acts on the shrunk reading, as in IDD. Subtraction beats no correction in expected squared error if and only if tr(ΓΣ_*c*_)/tr(Σ_*c*_ + Σ_*u*_) *>* 1/2, i.e. *ρR >* 1/2 for Γ = *ρI* : the reading must share more with the plate shift than it adds as noise. No correction can beat subtraction by more than subtraction’s error minus the drug-well noise (App. A.1, I).

### Intervals

A contrast is *resolved by line* (or *by drug*) when its registered cluster interval excludes 0, and *at the plate level* when its 95% leave-one-plate-out jackknife interval does (post hoc on Tahoe; approximate with 6 and 8 plates; App. A.2).

### Evidence words

|  |  |
|---|---|
| confirmatory | the single look at the predictor’s sealed test rows |
| pre-registered | fixed in writing before the result was computed (e.g., IDD and F1–F4 before any new-plate pair) |
| post hoc | found after seeing the data; a lead for a later test (*descriptive* if untested) |
| tie | not resolved; does not show equality |
| holds / not supported | a prediction was met or not |

Every claim’s tier: App. Table S10.

## 5 Results

Table 1 gives each experiment’s question and short answer.

**Table 1:** What each experiment asks and what it found.

| Experiment | Question | Answer |
|---|---|---|
| Tahoe plate pairs (5.1) | Does a correction re-move the plate differ-ence? | On new plates (pre-registered; mostly one drug), identify-then-denoise beats no cor-rection and, by line only (not by plate), subtraction. Post hoc: mainly by shrinking. Whether subtraction helps depends on the summary. |
| Transfer and instrument (5.2) | Do drug wells move as far as DMSO wells? Is the instrument clean? | Undetermined: Γ = *I* not rejected on either set; estimate below 1 (post hoc). Instrument not clean: its drug signal can bias Γ̂, not the truths. |
| L1000 (5.3) | Do the findings hold on another screen? Can di-agnostics pick the cor-rection? | Under summed errors every correction beats no correction; the selection rule is not sup-ported. |
| Predictor (5.4) | Does our stochastic cell model predict drug-specific responses? | Development-validation rows: highest full-profile correlation (point estimate), below the drug mean on the drug-specific score. Sealed test (confirmatory): the registered variant lost. Unseen drugs (post hoc): no drug-specific skill beyond the predicted drug effect. |

### 5.1 Tahoe plate pairs

### Question

does a correction remove the plate difference, and which part of identify-then-denoise (IDD) does the work? *Answer:* on new plates IDD errs less than no correction and, by line only (not at the plate level), than subtraction (pre-registered; mostly Adagrasib). Post hoc, under 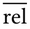, most of the gain comes from the shrink, and whether subtraction helps depends on the summary (details: App. A.3).

### Registered result

IDD was chosen post hoc on the selection pairs (not the lowest there: fusion and nonlinear per-component denoisers, not in Fig. **??**c, were lower) and frozen before any new-plate pair was read; on the new plates 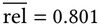 (Fig. **??**a). F1–F4 (Sec. 4), with 95% intervals over lines:

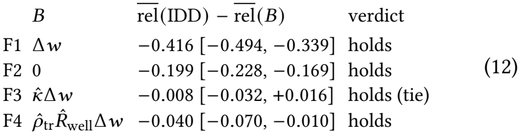

- **Caveat:** Adagrasib at 0.05 *µ*M supplies 85% of the pairs, its rows used before in a held-out-compound test (App. A.3). Without it (also registered): 0.891, still below 1, on few plate pairs.
- F3 is a tie, with no registered margin. Post hoc, under 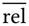 only F2 is resolved at the plate level (selection pairs: no contrast of IDD), and under RoS both scalars err less than IDD by line (the fitted one also at the plate level, unadjusted): F3 and F4 hold only under 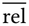.
- Further registered predictions on Tahoe were **not supported** (App. A.3), among them that IDD beats subtraction on the replicate plates (a tie).

### Post hoc readings

Eq. (10) on the same pairs, under 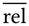:

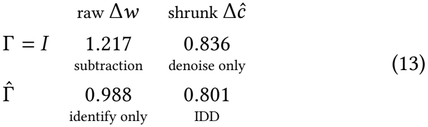

- Against no correction, the shrink alone gives most of IDD’s gain, the transfer alone little; under RoS the transfer alone gains about as much as IDD (Fig. **??**b).
- rel: 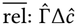 ties 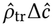(not in Fig. **??**), so no sign that 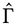 adds more than one extra scalar shrink below 1. RoS: 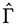even raises the error, by line (IDD 0.695, denoise only 0.646). So identification serves to test the transfer (Sec. 5.2), not to lower the error.
- Subtraction: above 1 under 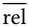, below under RoS (0.779); neither resolved at the plate level. The sign rule (Sec. 4; RoS) agrees: with Γ = *ρI*, the new plates’ 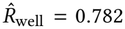 and the selection plates’ 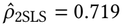 or 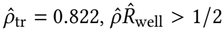; on the selection plates it straddles 1/2 (undecided).
- Other-drug median: lowest point error (0.733), but the best of many corrections compared post hoc, and its reference is the plate’s median drug, not DMSO: (*Y*_*r*_ −*m*_*l*_) −*Z*_*u*,−*d*_ = *τ*_*dl*_ −*ν*_*u*,−*d*_ +*ε*_*r*_. Plate-pair truths cannot see this (Sec. 4): on the new and replicate plates *ν* nearly cancels in the pair prediction Δ*Z* (Sec. 5.2).

### 5.2 The transfer and the instrument’s leak

*Question:* does Γ = *I* hold (the first assumption of subtraction), and is the instrument *Z* free of drug effects? *Answer:* on Tahoe the transfer is undetermined: the registered test, with little power at so few plates, does not reject Γ = *I*, though 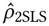 is below 1 (post hoc). The instrument is not clean (*ν* is large): it can bias 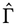 if (M2) fails, but not the truths, which do not use *Z* (App. A.4).

### Transfer

Registered on each set: the test of all *K* ^2^ entries of Γ = *I*, plates as clusters; 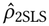 is post hoc on Tahoe. Intervals: ^*a*^ plate jackknife, unadjusted; ^*b*^ *ρ* where the test of Γ = *ρI* does not reject; ^*c*^ jackknife over batches of compound plates:

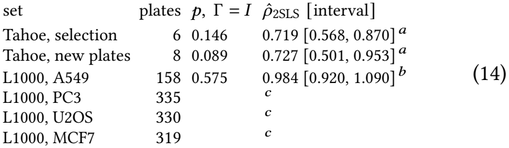

Where plates are many (L1000), the transfer is measured close to full, though the registered test rejects Γ = *I* on U2OS and MCF7, so subtraction’s first assumption can fail; the departure is small and changes the error little (Sec. 5.3). On Tahoe’s few plates it is undetermined. The conservative reading: the registered tests on Tahoe do not reject Γ = *I*; the gain of identify-then-denoise comes mainly from denoising (Sec. 5.1), which helps even when Γ = *I*.

- Post hoc, 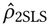 is resolved below 1 at the plate level on the selection plates (also with a *p*-value calibrated by simulation) and on the new plates, there not after Holm’s adjustment over the single-number readings (*p* = 0.103). The verdict follows the registered test, its false-positive rate at so few plates unverified.
- Pooled over all 14 plates (exploratory), no *ρ* in Γ = *ρI* passes, *ρ* = 1 included (*p* = 0.0058): either the transfer is not a scalar, or the other drugs’ effects in *Z* depend on dose or drug class, which can make *ν* move with *τ*_*dl*_ and break (M2); the design cannot tell which.

### Instrument (post hoc)

Size of *ν* on a plate: 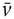, a line’s mean of *Z* − *w*_*u*_ over its units, against its mean shift 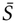 (Eq. (3)), median over lines. Within a pair (Δ: plate *a* minus *b*), Δ*Z* = ΓΔ*c* + Δ*ν* and *D*_*i*_ = ΓΔ*c* +noise. If Δ*ν* is uncorrelated with Δ*c* and with the truth’s noise (as is that noise with Δ*c* under (A)), they share only ΓΔ*c*, so E∥Δ*ν* ∥^2^ = E∥Δ*Z* ∥^2^ − E⟨Δ*Z, D*_*i*_ ⟩:

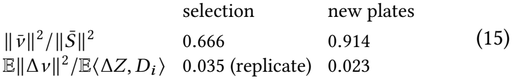

- *ν* is large on each plate (the median drug well is far from a DMSO well), but on the new and replicate plates (the latter only two plates, so no interval) it nearly cancels in Δ*Z*, the other-drug median’s 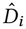; on the other selection pairs this is unresolved.
- Weak checks of (M2) (rebuilding *Z* without the row’s mechanism class) and of the estimator (a DMSO placebo) pass (App. A.4); whether *ν* biases 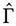 stays open.

### 5.3 Replication on L1000 and a prospective test

*Question:* do the Tahoe findings hold on another screen, and can truth-free diagnostics pick the correction in advance? *Answer:* under summed errors, every correction beats no correction there. Identify-then-denoise and subtraction differ little on the prospective lines; on A549 the difference is unresolved. The rule for choosing between them did no better than predicting a tie.

### The second screen

L1000 [45] measures landmark genes in bulk wells, not in single cells. We analyse one line at a time, so a unit (one line on one plate) is a plate. The public profiles are already normalised per plate; the test asks whether a correction removes the plate difference left. An A549 plate has many DMSO wells (median 19), so the reading is nearly noise-free 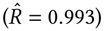.

### Replication (pre-registered)

After the Tahoe results were known, but before reading any L1000 expression value for this audit, we froze an addendum to the pre-registration that repeats the plate-pair test on L1000 (App. O). On the A549 line at the primary time, 24 h, it registered 9 claims: the contrasts of Fig. 2, already tested on Tahoe, each under both summaries, and the test of Γ = *I*. A claim replicates if it has the Tahoe sign under the same summary and is resolved at the plate level. Under summed errors every correction beats no correction (Fig. 2a). Under 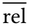, the Tahoe registered summary, only the other-drug median’s gain over no correction is resolved. In all, 4 claims replicate, 5 keep the Tahoe sign without being resolved, and 0 fail. At the secondary time, 6 h, 8 claims replicate and 1 fails: subtraction beats no correction under 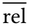 too, unlike on Tahoe. Post hoc, with plates clustered by batch of measurement beads, the 24 h verdicts stand and 5 of the 8 replications at 6 h remain (App. A.5).

**Figure 2:**
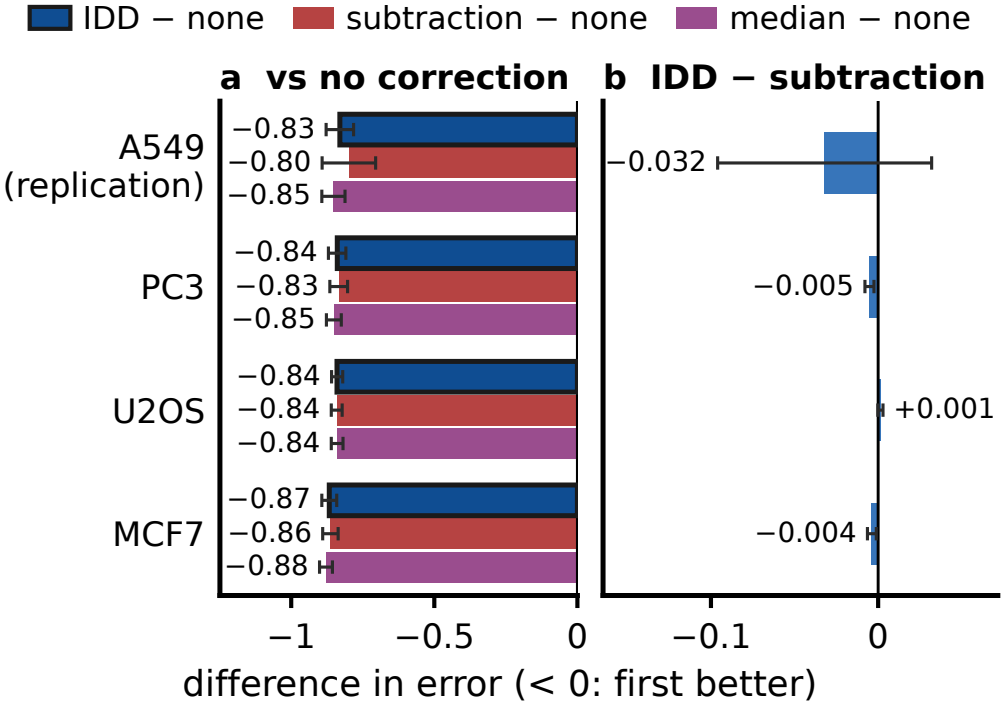
Plate-pair contrasts on L1000 (IDD: identify-then-denoise; median: other-drug median; none: no correction). (a) Corrections against none; (b) identify-then-denoise against subtraction (note the smaller scale). Bars: differences in the ratio of summed errors; below 0, the first correction errs less. Whiskers: 95% intervals that leave out one plate (A549) or one batch of compound plates (other lines). A549 at 24 h: pre-registered replication; other lines: pre-registered prospective test.

### Prospective test (pre-registered)

We took the 3 further L1000 lines with the most plates. Before building any truth, we computed for each line the reliability of the reading, the test of Γ = *I* and 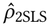, and froze a rule that names, from these diagnostics, the correction each line needs (App. A.5). From the rule we froze 12 predictions: for each line, each correction against no correction, and identify-then-denoise against subtraction. Of these, 10 hold, but most were easy: every correction beats no correction on every line. Both misses are in the contrast the rule exists for, identify-then-denoise against subtraction. On PC3 a predicted tie came out as a resolved but negligible gain; on U2OS a predicted gain was absent (Fig. 2b). The registered criterion, that every claim of a line holds, is met on MCF7 alone, so the rule is **not supported**. A second registered prediction, from the frozen diagnostics plugged into the expected errors behind the sign rule (Sec. 4), predicted a tie on every line and scores the same 10 of 12. Post hoc, the bound of Sec. 4 leaves almost no gain over subtraction on these nearly noise-free readings (App. A.5).

### 5.4 The stochastic predictor

#### Question

does a model that moves control cells to treated cells predict drug-specific responses better than simple baselines? It is a test case for the evaluation: the usual score *r*_line_ also rewards predicting the plate; gap_*w*_ removes that credit. *Answer:* its full-profile correlation has the highest point estimate. On the drug-specific score it trails the drug mean, and the registered variant lost the sealed test.

#### Model

Our predictor moves each DMSO cell of a unit to a predicted treated cell with a stochastic differential equation (SDE). It works in a latent space spanned by the columns of *Q*: the *K* components of *V* plus directions in which DMSO cells vary within a well (App. P):

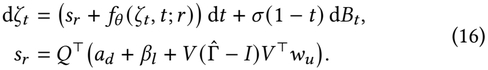

A DMSO cell with expression *x* starts at *ζ*_0_ = *Q*^⊤^(*x* − *m*_*l*_) and is output at *t* = 1 (Fig. 3). The linear *skeleton s*_*r*_ holds a drug effect *a*_*d*_ and a line effect *β*_*l*_, fitted additively to the training shifts, and the plate correction 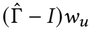, with a ridge-penalised 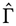. The network *f*_*θ*_ sees the row’s line, the unit’s DMSO cells and the drug, as an embedding and as the signature *Q*^⊤^*a*_*d*_. *σ* is a fixed scale, *B*_*t*_ a Brownian motion. The model is fitted by bridge matching [44, 46] and losses between predicted and observed sets of treated cells (App. P). Only surviving cells are sequenced, so any cell death enters the fitted drift, and rows that a drug nearly empties are not scored (App. H.12). It applies 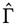 to the raw reading; using the shrunk one did not help (exploratory). So its results do not test our correction. Tahoe measures cells at a single time, so *t* is model time: the model is a stochastic map, not the cells’ real dynamics [48]. Time courses served post hoc, exploratory checks of the noise term with related models, not ours: on MIX-Seq trametinib (P-MX), the drift family closest to ours with an Ornstein–Uhlenbeck or learned noise, held-out time 12 h (interpolation) or the last, 48 h (extrapolation; App. T.1); on sci-fate A549 dexamethasone, a one-step transition model, held-out 6 h and 10 h (App. T.2).

**Figure 3:**
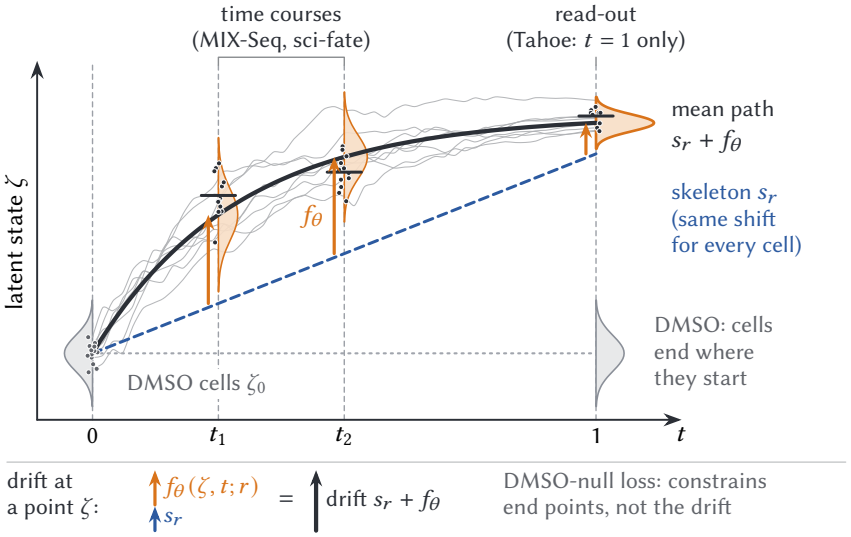
Eq. (16) in a single latent dimension (schematic). Simulated paths, not fits. DMSO cells start at *t* = 0 and, without a drug, stay put (grey). The skeleton *s*_*r*_ shifts every cell equally (dashed); *f*_*θ*_ bends the mean path (bold) and reshapes the cloud. The noise vanishes at the read-out *t* = 1, the single time Tahoe measures. Under the SDE, the Fokker–Planck equation carries the drift to the cells’ distribution; the converse does not hold (many drifts give the same distributions). Time courses add earlier times *t*_1_, *t*_2_ (exploratory; App. T.1, T.2). Dots, bars: illustrative observed cells and their mean.

#### Compared models

The *drug mean*, the simplest baseline, predicts the unit’s DMSO reading plus the drug’s mean training shift *S* in other lines. The *two-way additive* model adds a drug effect and a line effect to the DMSO reading; it is the skeleton without the transfer term. The *linear skeleton* is *s*_*r*_ alone. Our *Kronecker* model is kernel ridge regression over (drug, line) pairs, with the product of a drug and a line kernel. CPA, scGen and State are published models, trained from scratch on our training split.

#### Scores

The predictor is scored on the validation and test rows of the split of Sec. 3. The validation rows were used during development and model selection, and only then sealed. We call them *development-validation rows*; their scores are development results. The test rows were kept out of development and scored once (the *sealed test*). For a predicted profile *Ŷ*_*r*_ we use correlations across genes *g*:

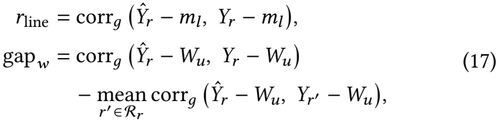

with ℛ_*r*_ up to 20 rows of other drugs on the same unit. *r*_line_, the usual benchmark score, credits everything that is right, including the plate term Γ*c*_*u*_ shared by all rows of the unit. gap_*w*_ correlates the predicted with the observed shift from the DMSO reading, then subtracts the mean correlation of the predicted shift with other drugs’ observed shifts on the unit. What all drugs of the unit share largely cancels, so gap_*w*_ *>* 0 only when the prediction matches its own drug better than the other drugs. We call one model higher or lower only when the 95% drug-bootstrap interval of the paired difference excludes 0; otherwise the models *tie*.

#### Development-validation rows

Our model has the highest *r*_line_ point estimate of the compared predictors, level with its no-signature variant (Fig. 4a; 0.400, +0.102 above the drug mean). On gap_*w*_ it is lower than the drug mean (paired difference −0.0066; Fig. 4b). Only scGen and the Kronecker model’s drug part are higher than the drug mean on gap_*w*_ (App. A.6). The *r*_line_ lead does not show drug skill: the two-way additive model reaches most of it, and the linear skeleton scores like the two-way model on both metrics (paired: a tie). In the one registered look at these rows after the seal, a longer-trained three-seed version of our model leads CPA, scGen and State on *r*_line_ and CPA and State on gap_*w*_, but trails scGen on gap_*w*_ (paired intervals; App. Table **??**). CPA and State chose their stopping point by their loss on these rows, which can only favour them, and none of the published models was scored on the sealed test.

**Figure 4:**
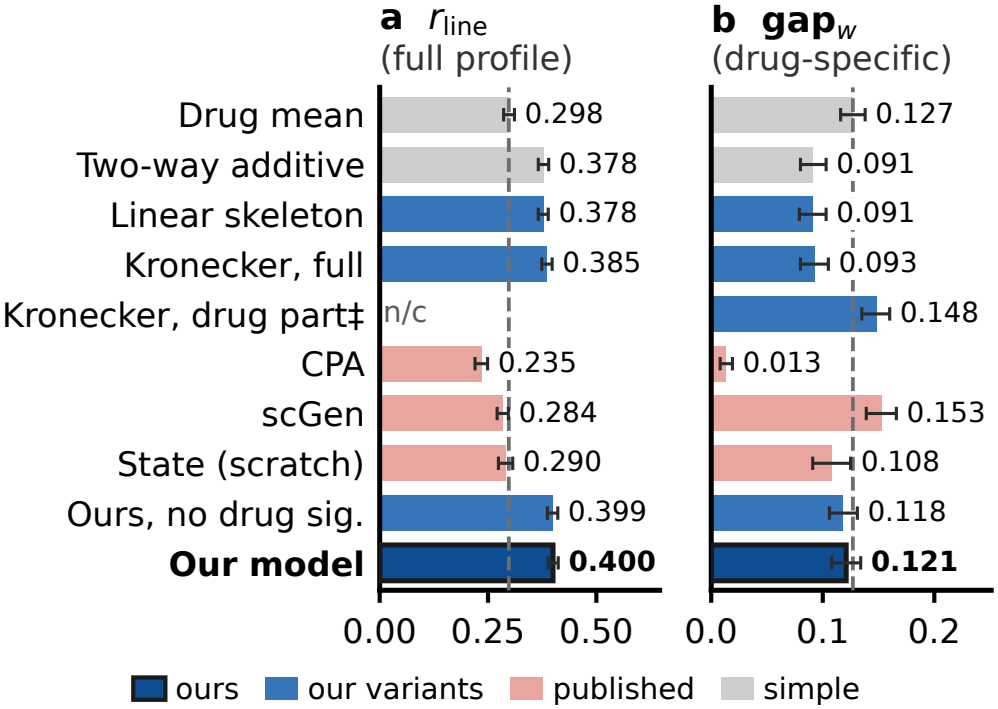
Predictors on development-validation rows (not the sealed test; these rows also served model selection). (a) *r*_line_; (b) gap_*w*_ (Eq. (17)). Dashed: the drug mean. Whiskers: 95% drug-bootstrap intervals per model, not paired tests (paired: Sec. 5.4). ‡The Kronecker drug part has no line effect and no plate term, which *r*_line_ rewards, so its *r*_line_ is low by construction. Ours, no drug sig.: without the signature input *Q*^⊤^*a*_*d*_.

#### Sealed test (confirmatory)

The single look at the test rows was registered for a variant, not for our model. This *separable variant* (not in Fig. 4) splits the drift into a plate part and a plate-free drug part, to keep the plate out of the drug effect. We had predicted that its gap_*w*_ would match or exceed those of our model and of the drug mean. This was **not supported**: its gap_*w*_ is lower than both. It is the predictor’s only confirmatory result. Our model, scored in the same look and compared afterwards (post hoc), again has a higher *r*_line_ than the drug mean but a lower gap_*w*_ (differences +0.104 and −0.0065). The linear skeleton reaches most of its *r*_line_ lead.

#### Unseen drugs (development data, post hoc)

Can the model predict treated cells of a drug held out of training (in folds within the training split), given only its descriptors (structure, targets, reference signatures), from which kernel ridge regression predicts the skeleton’s drug effect *a*_*d*_ ? Cells are compared by energy distance. *Answer:* no drug-specific skill beyond *a*_*d*_. The same SDE with a drug-free shift per unit in its skeleton beats the SDE in each of the 4 seeds (paired, post hoc; App. Table S52); shuffling drug embeddings changes little, so the largest remaining error is not drug-specific. Against a static network and a one-step map with the same inputs (each run per seed), the SDE wins on its seed average but not in every seed. With an Ornstein–Uhlenbeck reference it beats neither at any noise scale (App. T). On published benchmarks (each one’s primary score), it beats the perturbation mean only on GEARS’ sets, scoring as its Kronecker skeleton; run post hoc there, CPA scores below that baseline, and State, trained longer, trails it on the primary score but beats it on *r* and MSE, as our model does on Replogle–Nadig (point estimates; App. A.6, S.2).

## 6 Discussion

### What the audit shows

#### Holds

on new Tahoe plates, identify-then-denoise beat no correction (pre-registered, by line; also at the plate level, post hoc). It also beat subtraction, by line only. Both gains rest mostly on one compound used before there. On L1000, every correction beat no correction under summed errors. *Not settled:* whether subtraction beats no correction on Tahoe; the answer depends on how pairs are summarised and is unresolved at the plate level. *Not supported:* (a) the registered prediction of the fitted slope from a reliability of random cell halves, which is overstated; (b) the registered predictions of a gain over subtraction on the replicate plates and of a larger one on new plates than on selection pairs; (c) drug-specific skill of the predictor beyond the drug mean; (d) the rule that diagnostics choose the correction, which on L1000’s nearly noise-free readings did no better than predicting a tie; (e) predictions of little or no gain for the transfer on the held-out compound and for richer denoisers, both of which gained more (App. A.3). *Open:* whether the leak biases 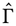, and why the full transfer matrix seems to add no more than one extra shrink factor (post hoc). Possible causes: drug wells truly move less, the reliability is still overstated, or the fixed DMSO position matters (Fig. 1, dotted).

### Limitations

Most results come from one screen. The L1000 evidence is one assay of per-plate-normalised bulk profiles, and its replication was registered after the Tahoe results were known. Identify-then-denoise was chosen post hoc on the selection pairs. Its new-plate test rests mostly on one compound, used before there, and on few plates, where plate-level tests are approximate (Sec. 4). Our intervals ignore the uncertainty in the estimated covariances and in 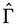, and no Tahoe interval includes retraining with other seeds.

We assume one transfer for all drugs, which the pooled-plate test questions (Sec. 5.2). Traceability is not correctness: the build checks that every number comes from a stored file, not that the code is right. The code, the pre-registration file and the predictions of the sealed looks are not yet public. The pre-registration’s dates are self-reported. The seal was procedural: the analysis account and the AI tools could read the sealed files (GenAI disclosure).

### Lessons for trustworthy evaluation

Beyond cells, the audit needs a reference that the confounder shifts but the treatment cannot reach, measured in replicate (here each unit’s DMSO wells), a second stand-in for the confounder (the other drug wells), a truth in which the treatment cancels (plate pairs), and held-out data kept unread until every choice is fixed. The recipe: (i) test every comparison at the level of the confounder; (ii) shrink the reference by a reliability measured where its noise enters (here between wells, not cells); (iii) state what any alternative reference measures against; (iv) report, next to the registered summary, one that near-zero truths cannot dominate; (v) score specificity against other treatments that share the confounder (gap_*w*_); and (vi) register a margin for a predicted tie (Sec. 5.3). An untested suggestion: first check with the bound of Sec. 4 that the largest possible gain over subtraction is worth having. Other fields would need their own checks.

### Future work

Plate effects may also act on the spread of the treated cells, or through a transfer that depends on drug activity; separating them from drug effects needs more plates per drug dose than Tahoe has. New registered tests are needed: of a rule that picks the correction from diagnostics, on noisy control readings (Sec. 5.3), and of the scalar *ρ* = 1 instead of all *K* ^2^ entries of Γ = *I*. Screens with drugs on several plates, drug classes spread across plates and DMSO wells at several positions would settle the transfer.

### Conclusion

On new Tahoe plates, identify-then-denoise beat no correction and, by line only, subtraction (pre-registered; largely one compound), mostly by shrinking the noisy reading (post hoc). Whether drug wells move less than DMSO wells stays undetermined on Tahoe. On L1000, truth-free diagnostics failed to pick the correction. The predictor’s lead on the usual score comes mostly from linear terms; it trails the drug mean on the drug-specific score, and its registered variant lost the sealed test.

### Reproducibility

The supplement holds proofs, all tables, the pre-registration record and the look ledger (App. Table S67). App. X traces every number to a stored result file, except one exploratory shape check (App. T.3).

## Acknowledgments

Withheld for anonymous review.

