## APPENDIX for "From Confounded Screens to Cell Dynamics: Causal Correction for Plate Effects Assisted Auditable Evaluation of Stochastic Drug-Response Predictors"


**Anonymous Author(s)**
Affiliation withheld for review


This supplement has two parts. **Part II**, the appendices (A, B, …), supports the main paper and follows its order: App. A gives the details behind each part of the main text, App. B lists every claim with its evidence tier, and a guide at the start of Part II says which appendix answers which question. **Part I** (Secs. Ext. 1–Ext. 7) is the extended text: an earlier, longer version of the whole paper, from which the main paper was condensed and then rewritten. We keep it because the main paper and Part II cite its derivations, Proposition S1, its notation (Table S1) and its tables and figures. Where Part I words a result, a tier or a caveat differently, the main paper and App. A hold. Its sections correspond to the main paper as follows: Secs. Ext. 1 and Ext. 2 to Secs. 1 and 2; Sec. Ext. 3 to Sec. 3 and the test of the transfer in Sec. 5.2; Sec. Ext. 5 to Sec. 4; Secs. Ext. 6.1, Ext. 6.2 and Ext. 6.3 to Sec. 5.1; Sec. Ext. 6.4 to Sec. 5.3; Sec. Ext. 4 and Secs. Ext. 6.5–Ext. 6.7 to Sec. 5.4; Sec. Ext. 7 to Sec. 6. Part I also keeps some language of proximal causal inference: the conditions (P0)–(P4) and run names such as “linear proximal bridge”. App. E explains why that reading is only approximate here, and App. W.1 maps its names onto those of the main paper. References of the form Sec. Ext. $n$ (Part I), App. A to X (Part II), Table S$n$ and Eq. (S$n$) point into this supplement, whose tables, figures, equations and propositions all carry an “S” prefix; references to the main paper name it.

### Part I: The Extended Text

#### Ext. 1 Introduction

This section is the long form of the main paper’s introduction, Sec. 1: it defines the terms used throughout Part I, among them unit, row, plate state, transfer, reliability, plate pairs and evidence tiers, and states each contribution with its numbers, tier and qualifiers. Where its wording differs from the main paper or App. A, those hold.

**Why predict perturbation responses.** A model that maps a perturbation (a drug or a genetic change) and a cell context to the treated cells serves the following purposes. First, it can help find treatments: it can rank compounds and cell lines before a wet-lab test [Lotfollahi et al., 2023, Zhang et al., 2025]. Second, it can help find mechanisms: a response is a causal contrast (what the cells do with the perturbation minus what the same cells would do without it), and separating a perturbation’s effect from the rest of the experiment is how screens map what genes and drugs do [Dixit et al., 2016, Replogle et al., 2022]. Third, a perturbed cell population is a high-dimensional stochastic system (many genes are measured per cell, with random variation from cell to cell), so a model whose parts keep a physical or causal meaning can carry over to similar complex biophysical systems [Hashimoto et al., 2016]. Each purpose requires the effect of the drug itself, not the effect of the experiment that measured it. In a drug screen the largest such experimental factor is the plate on which the treated cells are grown, and the next paragraphs show that it is confounded with the drug.

**The plate is an overlooked confounder.** Tahoe-100M profiles about 100 million cells from 50 cancer cell lines (cell populations grown in the lab, each from one tumour) under more than a thousand drug conditions (a drug at a dose) [Zhang et al., 2025]. Cells are grown in *wells*, small compartments of a *plate*. Each well receives one drug at one dose or only DMSO (dimethyl sulfoxide, the solvent of the drugs; such a well is a control). In a *pooled* screen every well holds a mix of all cell lines, told apart after sequencing. Each Tahoe plate carries many drugs, but a drug at a given dose sits on essentially one plate, and whatever differs between plates shifts every well of that plate. This is a property of the plate map (the layout that assigns each drug and dose to a plate and a well), not of pooled screens as such: in pooled genetic screens, cells with different perturbations share a well [Dixit et al., 2016, Replogle et al., 2022]. The plate is therefore a *confounder*, a common cause of which drug a well receives and of what is measured in it; its label is recorded, but what it does to the cells is not. We call one cell line on one plate a *unit* $u$ and one line in one drug well a *row*. The shift the plate gives the cells of unit $u$, measured from the line's average DMSO profile over all plates, is its *plate state* $c_u$ (Sec. Ext. 3). A model that sees only (drug, cell line) cannot separate plate from drug. Perturbation models, from latent arithmetic [Lotfollahi et al., 2019] to set transformers [Adduri et al., 2026], see the plate at most as a covariate, a batch label or through same-plate controls, and none estimates how far the plate's shift reaches a drug well; linear baselines remain hard to beat [Ahlmann-Eltze et al., 2025].

**The DMSO control is a biased and noisy ruler.** The usual fix subtracts the same plate's DMSO wells. This assumes (i) that the plate moves a drug well exactly as far as it moves the DMSO wells, and (ii) that the DMSO mean measures that move without error. Each assumption hides a question. *Identification:* let $Y$ be the expression profile of a cell of line $l$ (one value per gene) and $\mathrm{do}(d)$ the intervention “the well receives drug $d$”; the target is the drug effect $\tau_{dl} = \mathbb{E}[Y \mid \mathrm{do}(d), l] - \mathbb{E}[Y \mid \mathrm{do}(\text{DMSO}), l]$ at the same plate state. When the plate moves the DMSO wells by $c_u$, how far does it move a drug well? Writing that move as $\Gamma c_u$, assumption (i) is $\Gamma = I$ (the identity matrix), and the question is the *transfer* matrix $\Gamma$: when $\Gamma \neq I$ the DMSO reading is off by the plate-level bias $(\Gamma - I)c_u$. A *bridge*, a linear function of the DMSO reading fitted with the plate's other drug wells as *instrument* (moved by the plate, and required to be uncorrelated with this well's noise and, pooled over drugs, with its drug effect), estimates it. Under conditions stated in Sec. Ext. 3.1 this step relates to proximal causal inference, which recovers an effect from measured stand-ins of a confounder that is itself not measured [Miao et al., 2018, Shi et al., 2020, Tchetgen Tchetgen et al., 2024]; because the instrument is built from outcomes and is linked to this well's outcome by paths other than the plate state, that reading is only approximate here (App. E), and we use the step as an estimate of a plate-level bias. In short, the estimator needs the following. Which drug a cell receives depends on its plate, not on its line (up to well-position effects). The DMSO wells receive no drug. The other drug wells are uncorrelated with this well's noise and, pooled over drugs, with its drug effect; these are (M1) and (M2) of Sec. Ext. 3.1. The other drug wells also move with the DMSO reading in every direction; this is (M3). One transfer is shared by all drugs. The stricter condition of proximal inference, that the other drug wells relate to this well only through the plate state, fails in the pooled moments: they carry the other drugs' effects, and the plate map placed those drugs together with this well's drug (Sec. Ext. 3.1; App. E). *Prediction:* a unit's DMSO mean averages two wells; measured from the line's average DMSO profile, it is the plate state plus noise, $w_u = c_u + e_u$. Even the right $\Gamma$ applied to it carries the noise along, so the reading must first be shrunk by its *reliability*, the share of its variance that is plate state: $R = \sigma_c^2/(\sigma_c^2 + \sigma_u^2)$ for a single direction, with $\sigma_c^2$ the variance of $c_u$ and $\sigma_u^2$ that of $e_u$ (matrices in Sec. Ext. 3.2). If $e_u$ has mean zero and is uncorrelated with $c_u$, the best linear prediction of the drug well's plate shift $\Gamma c_u$ is $\Gamma R\, w_u$, not $\Gamma w_u$ (Prop. S1). We call this *identify-then-denoise* (IDD). Our predictor asks a further question, the *distribution* of the treated cells given the control cells (Sec. Ext. 4). It is a separate part of the work: it starts from the unit's raw DMSO cells and a bridge pulled toward $\Gamma = I$ (a ridge), not from the denoised reading, so its results do not test identify-then-denoise.

**How a correction is checked.** A correction of the plate is scored on *plate pairs*: the same drug at the same dose and the same line on two plates. Assuming the drug acts the same way on both plates, its effect cancels in the difference $D$ of the two wells, a plate difference plus noise: a truth that needs no proxy. A correction predicts $\hat{D}$ from the two plates' control readings (their DMSO wells or, for the median of the plate's other drug wells, those wells), never from the scored wells; its relative error is $\|\hat{D} - D\|^2/\|D\|^2$ (1 for predicting no difference), so lower is better. A set of pairs is summarised in two ways: the registered summary averages the per-pair ratios within clusters (drugs on the development pairs, lines on the new plates) and then over clusters; the ratio of summed errors, added post hoc on Tahoe and registered for L1000, $\sum_i \|\hat{D}_i - D_i\|^2/\sum_i \|D_i\|^2$, weights each pair by the size of its true difference. Pairs that share a plate are not independent, so every plate-pair contrast is also read at the plate level, leaving out one plate at a time (a leave-one-plate-out jackknife; Sec. Ext. 5): a contrast whose interval there excludes 0 is *resolved at the plate level*; a contrast whose interval excludes 0 only when drugs or lines are resampled (the registered intervals, which resample drugs on the development pairs and lines on the new plates) holds only by drug or by line. *Development* pairs come from the development bench, the Tahoe plates on which every method was built; *new plates* are Tahoe plates outside it. On the one pair of *replicate plates*, Tahoe plate 14 repeats plate 6 well for well (checked for the rows of the replicate-plate test, inferred for the development pairs on these plates). A prediction is *pre-registered* when its rule and expected outcome were frozen before its result was computed, sometimes on data already used in development; an estimator is *frozen* when it is not refit on the data that test it; *post hoc* marks a result found after seeing the data.

**Contributions.** Each contribution carries an evidence tier (App. Table S10). From strongest to weakest the tiers are: confirmatory; pre-registered on fresh plates or a fresh compound (the new plates, or a compound held out of every fit); pre-registered prospective; pre-registered on development data; pre-registered replication, frozen before its data were read but after the Tahoe results were known; and post hoc. The main paper groups the pre-registered kinds into a single tier (App. A.2). Post hoc results are leads for a later test. The qualifiers of each claim are in that table and in Sec. Ext. 6.1. The paper is an audit: it reports what holds, what is not settled, what is not supported and what stays open. Our second screen is L1000, the bulk-well, landmark-gene assay of the LINCS project [Subramanian et al., 2017]; what its replication and its prospective test add to each claim is detailed in Sec. Ext. 6.4.

- **Identify: a testable transfer of the plate to drug wells, with a measured leak.** With the DMSO mean as the reading of the plate state and the plate's other drug wells as instrument, a two-stage least-squares (2SLS) bridge estimates $\Gamma$: the reading is first predicted from the instrument, and the drug wells are then regressed on that prediction, so the reading's own noise drops out. Clustered at the plate, the registered test of all restrictions of $\Gamma = I$ does not reject it on the development plates ($p = 0.146$) or on the new plates ($p = 0.089$; Sec. Ext. 3.1). Post hoc, the scalar estimate $\hat{\rho}_{\mathrm{2SLS}}$ of $\rho$ in $\Gamma = \rho I$ lies below 1 on the development plates and is resolved there at the plate level (0.719, calibrated $p = 0.0092$). A similar value recurs on the new plates (0.727), unresolved there after Holm's adjustment over the one-restriction readings computed there, none designated in advance ($p = 0.103$). The trace moment and $\hat{\rho}_{\mathrm{tr}}$, the factor the correction applies, are unresolved on the new plates, and $\hat{\rho}_{\mathrm{tr}}$ on the development plates too. Whether drug wells move less than DMSO wells therefore stays undetermined. Pooled over all 14 plates (exploratory), every scalar transfer is rejected, and the least active drugs and plate 13 read closer to full transfer (descriptive; the interval of the least active drugs also contains the all-drug estimate). The instrument is not clean: it carries the other drugs' effects, so $\hat{\Gamma}$ is right only as far as (M2) of Sec. Ext. 3.1 holds. Rebuilt without the row's drug class (post hoc), it moves $\hat{\rho}_{\mathrm{2SLS}}$ by $-0.02$ jackknife standard errors and the trace summaries by $-0.009$ and $-0.014$. For the trace summaries this class-specific shift is detectable against a placebo that removes as many drugs at random ($p = 0.0099$), but every shift is far below one standard error. So the within-class part of the leak is small at this precision; associations through the other drugs of a plate's library are not checked (App. M). *What is new.* Plate normalisation, ComBat and RUV give control and treated wells the same loading on the plate factor, that is, they assume $\Gamma = I$ [Brideau et al., 2003, Johnson et al., 2007, Gagnon-Bartsch and Speed, 2012, Molania et al., 2019]. We estimate the transfer $\Gamma$, shared by all drugs, and with it the plate-level bias $(\Gamma - I)c_u$ that subtraction leaves; this makes $\Gamma = I$ a testable restriction rather than an assumption. It relates only approximately to a double-negative-control bridge [Shi et al., 2020]: proximal inference assumes positivity (every treatment occurs at every value of the confounder) [Miao et al., 2018, Tchetgen Tchetgen et al., 2024], which fails here by construction, and an exposure stand-in that reaches the outcome only through the confounder, which our instrument, built from outcomes, is not (App. E); the plate-pair evaluation below needs neither that reading nor its conditions.
- **Evaluate: a truth that needs no correction model, and a summary that decides the sign.** Plate pairs give a truth in which the drug cancels, so corrections are scored without any proxy assumption. On these truths subtraction is not reliably better than no correction: worse under the registered mean of per-pair ratios (1.217 on new plates vs 1), better under the post hoc ratio of summed errors, and resolved at the plate level under neither. Prop. S1(iv) gives the condition under which subtraction has a lower expected squared error than no correction (with a scalar transfer

$\Gamma = \rho I$, a noise-to-signal ratio, summed over directions, below $2\rho - 1$), which the size-weighted summary estimates and the mean of ratios does not. Evaluated in advance on further L1000 lines, the condition predicted that subtraction beats no correction on each of them, and it did, an easy prediction at their reliabilities (Sec. Ext. 6.4). *What is new.* That a mean of ratios and a ratio of sums can disagree is a known statistical fact; we are not aware of a perturbation benchmark in which it reverses the verdict on a standard correction, and we tie the reversal to a model condition. Replicate-based scoring is standard in screening [Malo et al., 2006, Mpindi et al., 2015]; here the repeats of a drug and line across plates, which the plate map creates incidentally, become the scoring target for plate correction in a pooled single-cell screen.

- **Denoise: an empirical-Bayes filter of the control.** Empirical Bayes estimates the spread of the true values from the data and pulls each noisy reading toward the average, the more so the noisier it is; here it replaces the two-well reading by its posterior mean (a matrix Wiener filter, which shrinks each direction of the reading by its own reliability), with the noise measured on the DMSO wells. Identify-then-denoise was chosen post hoc on the development pairs, where it was not the lowest, and then frozen. On 8 new plates it beats no correction, as pre-registered (0.801 vs 1). But 85% of the pairs are one compound, Adagrasib, whose rows on these plates had been used before, in the held-out-compound test. The fitted scalar, the DMSO difference times one slope fitted on the plate-pair truths of the other folds, ties it under the registered summary and, post hoc, errs less under the ratio of summed errors. Its gain over subtraction holds by line only. Post hoc, all that $\hat{\Gamma}$ adds to the shrunk reading is about one extra shrink factor, and the median of the plate's other drug wells errs less than identify-then-denoise by line, but it measures effects against the plate's median drug rather than DMSO; how each of these readings moves under the ratio of summed errors and at the plate level is in Sec. Ext. 6.1 and App. Table S10. Prospectively, on 3 further L1000 lines of per-plate-normalised profiles, chosen from metadata before any truth was built, identify-then-denoise, subtraction and the median of the plate's other drug wells each beat no correction on every line, under both summaries. The registered rule that used the transfer test and the reliability to choose between identify-then-denoise and subtraction was not supported: it missed on PC3 and U2OS and did no better than predicting a tie. The scalar plug-in of Prop. S1 (its scalar formula evaluated on the frozen diagnostics, a secondary reading added before any truth was built) put the difference between identify-then-denoise and subtraction near zero, an easy prediction at a reliability and a transfer near 1, and the addendum flagged that this conflicts with the rule on U2OS. The observed differences are small, but larger in magnitude than the plug-in values, which lie outside every observed interval; scored as registered, that is, as a predicted tie with subtraction on every line, the plug-in holds 10 of the 12 claims, as many as the rule, and misses on 2 of the 3 lines (Sec. Ext. 6.4).

- **Predict: a stochastic transport map.** An SDE (a stochastic differential equation: a linear skeleton plus a learned drift, with random noise) moves a unit's DMSO cells to predicted treated cells and is trained by matching the distribution of the cells it ends with to the observed treated cells. On development-validation rows (validation rows used during development and then sealed; Sec. Ext. 5) it has the highest point estimate of the line-centred correlation $r_{\text{line}}$ in our comparison (0.400, level with its variant without the drug signature). This score credits the plate, and the two-way additive model already reaches most of the lead. But the model trails the drug mean on $\text{gap}_w$, a score of the drug-specific part of a prediction (both defined in Sec. Ext. 5). Its registered variant, scored in our one confirmatory test, had a lower $\text{gap}_w$ on the sealed test than both our model and the drug mean. Post hoc, on an inner split of the training rows whose hold-out also chose the model's checkpoints, its lead over the drug mean on $r_{\text{line}}$ and over the linear skeleton holds for each of 5 training seeds; on $\text{gap}_w$ every seed but one ties the drug mean, and the remaining seed falls below it (App. R). This covers seed variation on training rows, not on the development-validation or test rows.

- **Audit: a reusable protocol.** Every registered prediction is frozen before its result is computed and every other result is labelled post hoc, the validation rows are sealed, the sealed test is looked at once, a look ledger dates every look at a sealed set, permutation controls and leakage checks probe the scores, and the release build fails on any printed number that no pipeline wrote. *What is new.* Each part has precedents: pre-registration [Nosek et al., 2018], blind analysis [Klein and Roodman, 2005, MacCoun and Perlmutter, 2015], the reusable holdout [Dwork et al., 2015] and internal audits [Raji et al., 2020]. The recipe joins them for a benchmark of correction and prediction methods and makes the build enforce the traceability of every number; it is what exposed the results above that were not supported.

What “auditable” means here, and what it does not guarantee, is stated in Sec. Ext. 7. The audit could carry over to settings with these features: a reference that the confounder moves but the treatment does not reach; a second proxy with separate noise; replicates of the reference; a truth that needs no proxy; and a sealed split. Examples are scanner sites in multi-site imaging and periods in online experiments; each would need its own checks. Sec. Ext. 7 states these preconditions, the recipe, its failure modes and the mappings. Our evidence comes from Tahoe-100M, with a pre-registered replication of the plate-pair part on a single line of L1000, registered after the Tahoe results were known, and a pre-registered prospective test on 3 further L1000 lines (Sec. Ext. 6.4).

**The study in brief.** Analyses of drug screens often assume that the control wells of a plate measure exactly how the plate itself has changed the cells, and subtract them. We test this on a large public screen and find that subtracting the controls is not reliably better there than doing nothing. We first estimate, from the control wells and from the other drugs on the same plate, how strongly the plate’s shift reaches a drug well. We then remove the measurement noise of the control reading before using it. To score such corrections without relying on any of them, we compare the same drug in the same cell line on two plates: the drug’s effect cancels, and only the plate difference remains. On plates not used in development, the corrected reading has a lower error than no correction, as registered, though most of those comparisons involve one compound. Post hoc, so does the median of the plate’s other drug wells, which measures a drug against the plate’s median drug rather than against the controls. Plain subtraction of the controls is not reliably better than no correction: which of subtraction and no correction appears better depends on how the comparisons are averaged. On a second screen, whose profiles are already normalised per plate and which has many control wells per plate, the corrected reading, plain subtraction and the plate median all beat no correction when errors are summed over pairs. They do so also on further cell lines chosen in advance, and they remove most of the plate difference. A rule written in advance, which used a test of the transfer and the reliability of the control wells to tell whether the corrected reading or plain subtraction would do better, was not supported. With so many control wells and a transfer close to full, the corrected reading and subtraction hardly differ. Our denoising proposition, evaluated before the results, put their difference near zero, which is easy to predict in this setting, and scored as registered it was no more accurate than the rule (Sec. Ext. 6.4). A model of how treated cells move away from their control state predicts the whole expression profile well, but not the part specific to the drug, and its registered variant lost the single sealed test. Every registered prediction was frozen before its result was computed, every other analysis is labelled post hoc, and every number in the paper is produced by code from stored files, apart from the exploratory shape check of App. T.3.

### Ext. 2 Related Work

This section extends the main paper’s related work, Sec. 2. For perturbation models, plate normalisation, instruments and shrinkage, and population dynamics it says what the paper borrows, and its last paragraph says what the paper adds.

**Perturbation models.** scGen, CPA, chemCPA and SAMS-VAE shift or disentangle perturbations in a latent space [Lotfollahi et al., 2019, 2023, Hetzel et al., 2022, Bereket and Karaletsos, 2023]. CellOT and CellFlow learn transport maps and flows [Bunne et al., 2023, Klein et al., 2025]. A *transport map* moves each control cell to a predicted treated cell so that the moved population matches the treated population; a *flow* makes the same move continuously over time. State maps sets of control cells to sets of perturbed cells with a set transformer, a network that reads a whole set of cells at once in any order [Adduri et al., 2026], and GEARS uses a graph of known gene–gene relations [Roohani et al., 2024]. Linear models match them on several benchmarks [Ahlmann-Eltze et al., 2025], and Systema shows that response metrics are largely driven by variation shared across perturbations [Viñas Torné et al., 2026]; PerturBench benchmarks such models across tasks and metrics [Wu et al., 2025]. Predicting the response common to all perturbations already scores well, which is why we also score the drug-specific part of a prediction (Sec. Ext. 5). The Virtual Cell Challenge sets up a recurring open benchmark of such response predictions [Roohani et al., 2025]. Some of these models see the plate. CPA takes *covariates*, extra labels such as the plate. Each covariate has a learned embedding, added to the drug’s effect in the latent space in the same way for control and treated cells; we give CPA the plate this way (Sec. Ext. 5). chemCPA encodes a drug by its molecular structure, and CellFlow conditions its flow on perturbation embeddings, so that both can predict drugs never seen in training. We did not run either on our unseen-drug folds, so the unseen-drug comparison of Sec. Ext. 6.6 has no published model among its comparators. Other single-cell drug screens also multiplex samples: sci-Plex labels the cells of each well before pooling them [Srivatsan et al., 2020], MIX-Seq pools cell lines in one well, as Tahoe does [McFarland et al., 2020], and scPerturb collects such data sets [Peidli et al., 2024]. We did not test the plate analysis on them.

**Plate normalisation in screens.** High-throughput screens are corrected plate by plate. Sample-based normalisation subtracts the plate median of the sample wells, assuming that most of them carry no effect; B-scores also remove row and column trends within a plate, by repeatedly subtracting row and column medians, and divide by a robust spread [Brideau et al., 2003, Malo et al., 2006]. These normalisations degrade when many wells of a plate carry an effect, as in drug-sensitivity screens with high hit rates [Mpindi et al., 2015]. Controls placed at the plate edge carry its edge effects (uneven cell seeding and evaporation at the periphery) rather than the state of the plate as a whole [Lundholt et al., 2003], so controls scattered over the plate are recommended [Mpindi et al., 2015]. Image-based profiling faces the same choices: its recommended workflows normalise each feature against the plate's control wells or against all of its wells [Caicedo et al., 2017], and batch effects across plates, batches and laboratories remain after such normalisation, which benchmarks of batch-correction methods address [Arevalo et al., 2024]. L1000 profiles [Subramanian et al., 2017], bulk-well measurements of a panel of landmark genes, are normalised per plate in a similar way (Sec. Ext. 6.4). Our instrument $Z_{u,-d}$ (the subscript $-d$: all drugs of unit $u$ except the row's own) is such a median taken within the unit: the component-wise median of the outcomes of the unit's other drugs (Eq. (S2)). We use it to fit the bridge (Sec. Ext. 3.1) and, post hoc, also score it directly as a correction: it has the lowest point error of the corrections of Table S2, but it measures a drug's effect against the plate's median drug rather than DMSO (Sec. Ext. 6.1). ComBat removes each batch's shift and scaling of every gene and shrinks these per-gene estimates toward a prior fitted across genes by empirical Bayes [Johnson et al., 2007], so it already asks how noisy a batch estimate is. RUV (“remove unwanted variation”) estimates the unwanted factors from *negative controls*, measurements that the treatment cannot affect, and regresses them out [Gagnon-Bartsch and Speed, 2012]; a later version, RUV-III, also uses technical replicates [Molania et al., 2019]. We compare with ComBat and with our port of RUV-III, which reads the unwanted factor from the DMSO readings, on replicate plates only (Sec. Ext. 6.2). CINEMA-OT separates confounding variation from the treatment signal before matching treated to control cells [Dong et al., 2023]. ComBat and RUV give control and treated samples the same loading on the plate factor. A transfer $\Gamma \neq I$ (Sec. Ext. 1) is an interaction between sample type (control or treated) and plate factor, which these models do not include; the bridge estimates it, and the denoising step of Sec. Ext. 3.2 then asks how noisy the control reading is.

**Instruments, proxies, measurement error and shrinkage.** Proxy (proximal) identification recovers a causal effect when the confounder is not measured but proxies of it are: a *negative-control outcome*, which the treatment cannot change, and a *negative-control exposure*, which is related to the outcome only through the confounder [Miao et al., 2018, Shi et al., 2020]; Tchetgen Tchetgen et al. [2024] review the approach. Mapped onto the screen, the confounder would be the plate state $c_u$, the negative-control outcome the same-plate DMSO reading and the negative-control exposure the other drugs' readings (our instrument). But an exposure stand-in must reach the outcome only through the confounder, and ours, built from the other drugs' outcomes, does not in the pooled moments (Sec. Ext. 3.1); we use this literature for its bridge estimators, not for its identification result (App. E). The central object of proximal identification is a *bridge*: a function of the negative-control outcome that stands in for the confounder's contribution to the outcome, fitted so that what remains of the outcome is unrelated to the negative-control exposure (ours is Eq. (S3)). Bridges have been fitted with kernels [Mastouri et al., 2021], deep networks [Xu et al., 2021], semiparametric estimators (which model the bridge but leave the rest of the data distribution unrestricted) [Cui et al., 2024] and doubly robust estimators (which stay correct if either the outcome bridge or a treatment-side counterpart is correctly specified) [Cui et al., 2024, Kallus et al., 2026, Chernozhukov et al., 2022]. We fit our neural-network bridge by the kernel maximum-moment restriction [Zhang et al., 2023, Muandet et al., 2020]: with a *kernel* (a similarity between pairs of inputs, which defines a class of smooth functions), the loss is the largest squared covariance between the bridge's residual and any bounded smooth function of the instrument in that class, which the kernel gives in closed form. Instruments undo the attenuation of a slope by a noisy regressor, while prediction wants the attenuated slope: the contrast between structural estimation and regression calibration [Fuller, 1987, Carroll et al., 2006]. A scalar example shows both, assuming (i) a linear outcome $y = \rho c + \varepsilon$ in a true regressor $c$ that is read only as $w = c + e$, and (ii) $c, e, \varepsilon$ uncorrelated with mean zero, $\mathrm{Var}(c) = \sigma_c^2$, $\mathrm{Var}(e) = \sigma_u^2$. Least squares of $y$ on $w$ then converges to $\rho R$, not $\rho$, with the *reliability* $R = \sigma_c^2/(\sigma_c^2 + \sigma_u^2) \leq 1$ (attenuation, or regression dilution). An *instrument* $z$ that (iii) moves with $c$, $\mathrm{Cov}(z, c) \neq 0$, and (iv) is uncorrelated with $e$ and $\varepsilon$ gives $\mathrm{Cov}(y, z)/\,\mathrm{Cov}(w, z) = \rho$, the slope as a property of the system ((iii) and (iv) are the scalar form of (M3) and (M1) in Sec. Ext. 3.1). To predict $y$ from a new noisy reading $w$, however, the best linear predictor is $\rho R\, w$ ($\rho$ plays the role of the scalar transfer in $\Gamma = \rho I$): the structural slope applied to the best linear estimate $Rw$ of $c$ (regression calibration). Sec. Ext. 3.2 uses the matrix form of both. Shrinking noisy means is empirical Bayes [Efron and Morris, 1973]: assuming the true values of many units come from a common distribution (the prior), that distribution is estimated from the units themselves, and each noisy reading is replaced by its *posterior mean* $\mathbb{E}[c \mid w]$. With $c$ and $e$ Gaussian this is $Rw$, which pulls a reading toward the mean, the more so the noisier it is; its matrix form is the Wiener filter of signal processing. The general form is Tweedie's formula [Robbins, 1956, Efron, 2011]: for Gaussian noise $e$ of known variance $\sigma_u^2$, independent of $c$, and any prior, $\mathbb{E}[c \mid w] = w + \sigma_u^2 \frac{\mathrm{d}}{\mathrm{d}w} \log \pi(w)$, with $\pi$ the density of the readings. Only the *score* $\frac{\mathrm{d}}{\mathrm{d}w} \log \pi$ is needed, and (denoising) score matching estimates it from samples alone [Hyvärinen, 2005, Vincent, 2011, Song et al., 2021].

**Dynamics models of cell populations.** Neural ODEs and SDEs (ordinary and stochastic differential equations whose right-hand side is a neural network) learn a drift from data [Chen et al., 2018, Li et al., 2020]. In $\mathrm{d}\zeta_t = b(\zeta_t)\,\mathrm{d}t + \sigma\,\mathrm{d}B_t$ a cell state $\zeta_t$ moves with the velocity $b$, the *drift*, plus random kicks of size $\sigma$ from a Brownian motion $B_t$ (an ODE has $\sigma = 0$). Single-cell work connects populations measured at several times with Langevin potentials, optimal transport and Schrödinger bridges [Hashimoto et al., 2016, Yeo et al., 2021, Schiebinger et al., 2019, Shi et al., 2023, Tong et al., 2024]. Langevin potentials use a drift $b = -\nabla\Phi$ that moves cells downhill on a learned landscape $\Phi$. Optimal transport matches the earlier to the later population so that cells move least in total. Schrödinger bridges find the random process closest to pure Brownian motion that starts at the earlier population and ends at the later population (unrelated to the proximal bridge above). From a single snapshot the drift itself is not identified [Weinreb et al., 2018]: when cells are measured at one time and none is followed over time (sequencing destroys the cell), different drifts produce the same observed populations. Tahoe has a single read-out time, so our SDE is a stochastic transport map (a linear skeleton plus a learned drift that moves a unit's control cells to its treated cells; Sec. Ext. 4). It has the Langevin form only in part: its drift is not the gradient of a potential and its noise vanishes at the read-out, so it is not an overdamped Langevin system ($\mathrm{d}\zeta = -\nabla\Phi\,\mathrm{d}t + \sigma\,\mathrm{d}B_t$ with constant $\sigma$; App. T).

**Dynamics models: what our predictor borrows.** These models learn how a state changes rather than where it ends. Neural ODEs and SDEs fit the drift, and possibly the diffusion, by backpropagating through a solver [Chen et al., 2018, Li et al., 2020]. At the other end, sparse regression recovers a short symbolic drift from a library of candidate terms [Brunton et al., 2016], and physics-informed networks add the residual of a known equation to the loss [Raissi et al., 2019]. Our predictor sits between these: its drift is a neural network, but its form is fixed by the screen (a linear skeleton plus a correction), and its terminal loss matches the simulated and observed cell distributions (the weak form of the Fokker–Planck equation reduces to this matching). The model borrows from statistical physics, and only in part. The population law of a drift plus Brownian noise obeys the Fokker–Planck equation [Risken, 1989], and we fit the weak form of that equation at the read-out. As the previous paragraph notes, the model is not an overdamped Langevin system, so it has no stationary Gibbs law. From the single-cell methods above we take bridge matching [Shi et al., 2023, Tong et al., 2024]; growth-aware unbalanced transport [Sha et al., 2024] belongs to the same line. Because a single snapshot does not identify the drift (previous paragraph), we do not claim a recovered drift; the physics acts as a structured prior on a transport map from a unit's control cells to its treated cells (Sec. Ext. 4).

**What this paper adds to these lines.** *Transfer.* Plate normalisation, ComBat and RUV assume that the plate moves control and treated samples alike ($\Gamma = I$), or, as in RUV-III, use technical replicates of the samples to estimate the unwanted factor. Proximal identification is usually applied where positivity holds, so that each treatment is observed at every value of the confounder. In a screen that pools cell lines but arrays drugs (the plate map puts one drug at one dose in each well), positivity fails by construction, because a drug at a dose meets essentially one plate. We estimate the transfer $\Gamma$ that all drugs share, and with it the plate-level bias $(\Gamma - I)c_u$ that subtraction leaves, and test $\Gamma = I$ instead of assuming it; under the conditions of Sec. Ext. 3.1 the estimate relates, only approximately, to a double-negative-control bridge (App. E). *Truth.* Benchmarks of perturbation models score predictions against measured responses, which contain the plate. Plate pairs, the same drug at the same dose and the same line on two plates, give a target in which the drug cancels, so a plate correction is scored without a model of the correction itself; replicate plates, standard in screening, are the designed special case. *Summary.* Normalised metrics are routinely averaged over perturbations or pairs [Viñas Torné et al., 2026, Wu et al., 2025]. On plate pairs, the choice between a mean of per-pair ratios and a ratio of summed errors reverses the point comparison of subtraction with no correction; on Tahoe neither direction is resolved at the plate level. The sign condition of Prop. S1(iv) concerns the size-weighted summary, and it agrees with the sign of that summary wherever it decides it. It decides that sign non-trivially only on the Tahoe new plates, where the sign holds by line but is not resolved at the plate level; it decides it trivially on L1000 and does not decide it on the development plates (Sec. Ext. 6.4). *Protocol.* Pre-registration, blind analysis, the reusable holdout and internal audits are established [Nosek et al., 2018, Klein and Roodman, 2005, MacCoun and Perlmutter, 2015, Dwork et al., 2015, Raji et al., 2020]; we combine them with a look ledger and a build that fails on any untraced number, as a recipe for benchmarks of correction and prediction methods (Sec. Ext. 7). Each of these contributions is developed on Tahoe-100M; the plate-pair part is replicated on one L1000 line and tested prospectively on further L1000 lines (Sec. Ext. 6.4).

#### Ext. 3 Setup and Plate-Level Bias Correction

This section is the long form of the main paper's Sec. 3, with the notation of Table S1. It asks how far the plate's shift reaches a drug well and how that transfer is estimated and tested (Sec. Ext. 3.1), why the reading is shrunk before the transfer is applied and when subtraction helps (Sec. Ext. 3.2), and what the instrument adds to a mixed model (Sec. Ext. 3.3).

**Data and notation.** Table S1 lists the main symbols. A screen has plates $p$ (grids of wells handled together, each well a separate culture), wells and cell lines $l$ (cancer cells grown in the lab from one patient's tumour). Every well holds the same pool of lines (each cell's line is read from its genotype) and receives one drug $d$ or DMSO, the control. A *row* $r$ is one line in one drug well, with drug $d = d(r)$, line $l = l(r)$ and plate $p = p(r)$; its *unit* $u = u(r) = (l, p)$ is that line on that plate, and all rows of a unit share the unit's DMSO wells. Each cell $i$ is measured as a vector $x_i \in \mathbb{R}^G$ of log-normalised expression on $G = 2{,}000$ highly variable genes: $x_{ig} = \log(1 + 10^4 x_{ig}^{\mathrm{raw}} / \sum_{g'} x_{ig'}^{\mathrm{raw}})$, with $x_{ig}^{\mathrm{raw}}$ the cell's read count of gene $g$ and the sum over the same $G$ genes, not over all genes of the cell. The scaling removes differences in sequencing depth between cells, and the logarithm makes the variance of a gene less dependent on its mean. The genes were selected once, by dispersion, on the DMSO cells of the development plates, which are training cells; no treated cell entered the choice (App. Table S13). Averaging cells gives the row's outcome $Y_r = n_r^{-1} \sum_{i \in \mathcal{C}_r} x_i$ over its $n_r$ cells $\mathcal{C}_r$, the unit's DMSO reading $W_u \in \mathbb{R}^G$ (the same mean over the line's cells in the unit's DMSO wells; two wells per unit on our plates) and the line's baseline $m_l$ (its DMSO mean over all plates). The instrument $Z_{u,-d}$ summarises the outcomes $Y_{r'}$ of the *other* drugs' rows $r'$ on the same unit, never row $r$ itself or another row of drug $d$ (Eq. (S2)). Every model predicts a shift of the same control, $\hat{Y}_r = W_u + \hat{\Delta}_r$, with $\hat{\Delta}_r$ the model's predicted shift.

**Why the plate confounds the drug.** Drug assignment does not depend on the line, since every line sits in every well: $P(d \mid p, l) = P(d \mid p)$. It does depend on the plate: the plate map fixes which drugs a plate receives, and a drug at a given dose sits on essentially one plate, so $P\big(p = p(d) \mid d\big) \approx 1$, with $p(d)$ the plate that carries most wells of drug $d$, and $P(d \mid p) \neq P(d)$. The plate also shifts every well it holds, so it is a common cause of drug and outcome. What the plate does to the cells of unit $u$ (handling, reagents, culture conditions shared by the unit's wells) is the *plate state* $c_u$, a vector of shifts over genes. The plate label is recorded but $c_u$ is not, and adjusting for the label fails because a drug has no second plate to compare with (no overlap). The plate state $c_u$ lies on the back-door path $d \leftarrow p \rightarrow c_u \rightarrow Y_r$, a non-causal route from drug to outcome through their common cause. Each drug meets one realised plate, so the plate's share of its shift cannot be averaged out within the drug; if drugs were randomised over many plates, averaging would remove it. Conditional on the realised plate map, $c_u$ is therefore an unmeasured confounder, the latent variable of the plate-level bias model below (read as a random draw, the same term is a random effect whose realised value

**Table S1: Notation used throughout.** The main indices and variables, what they mean in plain words, and how they are computed. Conventions: a hat ($\hat{\Gamma}$) is an estimate; a tilde ($\tilde{S}$) is centred within the cell line; a bar ($\bar{a}_l$) is a mean. Full specification with all constants: App. P.

| Symbol | Meaning | Definition / formula |
|---|---|---|
| *Indices (subscripts)* | | |
| $p$ | a plate: a batch of wells handled together | recorded label |
| $l$ | a cell line; every well holds all lines | recorded label (read from each cell’s genotype) |
| $d$ | a drug at one dose; DMSO is the no-drug control | recorded label |
| $u = (l, p)$ | a *unit*: line $l$ on plate $p$ | all cells of line $l$ in the wells of plate $p$ |
| $r$ | a *row*: line $l$ in one drug well | carries $d(r), l(r), p(r)$ and its unit $u(r) = (l(r), p(r))$ |
| $r'$; $-d$ | another row of the same unit; “excluding drug $d$” | $r' \in \mathcal{R}_{u,-d} = \{\text{fit rows of unit } u \text{ whose drug is not } d\}$ |
| $i$; $g$; $k$ | a single cell; a gene; a bridge component | $g \leq G = 2{,}000$ genes, $k \leq K = 20$ components |
| *Measured quantities (gene space, $\mathbb{R}^G$)* | | |
| $x_i$ | expression of cell $i$ | counts scaled to a fixed total over the $G$ genes, then $\log(1 + \cdot)$ |
| $\mathcal{C}_r, n_r$ | the cells of row $r$; their number | $n_r = \lvert\mathcal{C}_r\rvert$ |
| $Y_r$ | outcome: mean expression of the row’s cells | $Y_r = n_r^{-1} \sum_{i \in \mathcal{C}_r} x_i$ |
| $W_u$ | DMSO reading: mean expression of line $l$ in plate $p$’s DMSO wells | $W_u = \lvert\mathcal{C}_u\rvert^{-1} \sum_{i \in \mathcal{C}_u} x_i$, $\mathcal{C}_u$ the line’s cells in those wells |
| $m_l$ | baseline of line $l$ | mean DMSO profile of line $l$ over all plates |
| $S_r$ | shift of a row from its own plate’s control | $S_r = Y_r - W_{u(r)}$ |
| $\hat{Y}_r$; $\hat{\Delta}_r$ | a model’s prediction of $Y_r$; its predicted shift | $\hat{Y}_r = W_{u(r)} + \hat{\Delta}_r$ |
| *Model of Eq.* (S1) *(bridge coordinates, $\mathbb{R}^K$)* | | |
| $V$ | the $K$ bridge components (directions in gene space) | top-$K$ right singular vectors of the line-centred training outcomes $Y_r - m_{l(r)}$ (training drug rows and DMSO rows, i.e. a line in a DMSO well; App. Eq. (S24)) |
| $c_u$ | plate state: what plate $p$ does to line $l$’s cells (not measured) | enters every well of the unit |
| $\tau_{dl}$ | effect of drug $d$ in line $l$ on a common plate (the target) | $\mathbb{E}[Y \mid \text{do}(d), l] - \mathbb{E}[Y \mid \text{do}(\text{DMSO}), l]$ with $c_u = 0$ |
| $\Gamma$ | transfer: how much of $c_u$ reaches a drug well | $K \times K$ matrix; $\Gamma = I$ means all of it (plain DMSO subtraction) |
| $\hat{\rho}_{\mathrm{2SLS}}$; $\hat{\rho}_{\mathrm{tr}}$ | scalar summaries of the transfer | 2SLS estimate of $\rho$ in $\Gamma = \rho I$ (tested at the plate level, Sec. Ext. 3.1); $\operatorname{tr} \hat{\Gamma}/K$ of the free bridge (the $\hat{\rho}$ of $\hat{\rho}\hat{R}$, Sec. Ext. 6.1); one-restriction readings: the trace moment $\operatorname{tr}(\tilde{Z}^\top \tilde{Y})/\operatorname{tr}(\tilde{Z}^\top \tilde{W})$ and $\rho_{\mathrm{DMSO}}$ (Sec. Ext. 3.1), $\rho_{\mathrm{iv}} = \operatorname{tr}(\hat{\Gamma} C_{WW})/\operatorname{tr} C_{WW}$ and $\rho_{\mathrm{DD}} = \operatorname{tr} C_{DD}/\operatorname{tr} C_{YW}$ (App. J.3) |
| $e_u$; $\varepsilon_r$ | noise of the DMSO reading; noise of the drug well | $e_u = W_u - m_l - c_u$; $\varepsilon_r = Y_r - m_l - \tau_{dl} - \Gamma c_u$ |
| $w_u$ | line-centred DMSO reading | $w_u = W_u - m_l = c_u + e_u$ |
| $Z_{u,-d}$ | instrument: median of the other drugs’ outcomes on the unit | Eq. (S2); $Z_{u,-d} = \Lambda c_u + \nu_{u,-d}$ with $\Lambda = \Gamma$ |
| *Denoising, Eq.* (S6) | | |
| $\Sigma_c$; $\Sigma_u$ | spread (covariance) of the plate state; of the reading noise | $\Sigma_c = \operatorname{Cov}(c_u)$, $\Sigma_u = \operatorname{Cov}(e_u)$ |
| $R$ | reliability: the share of the reading that is plate state | $R = \Sigma_c(\Sigma_c + \Sigma_u)^{-1}$; scalar case ($\Sigma_c = \sigma_c^2 I, \Sigma_u = \sigma_u^2 I$): $\sigma_c^2/(\sigma_c^2 + \sigma_u^2)$ |
| $\hat{g}_u$ | denoised plate term of unit $u$ | $\hat{g}_u = \hat{\Gamma}\hat{R}_u\,(W_u - \hat{m}_l)$, $\hat{R}_u = \hat{\Sigma}_c(\hat{\Sigma}_c + \hat{\Sigma}_u)^{-1}$ |
| $a, b$; $\Delta y$; $\Delta w$ (Prop. S1) | two units of a line with the same drug and dose; their target difference; their reading difference | $\Delta y = Y_{r_a} - Y_{r_b} = \Gamma(c_a - c_b) + \xi$, $\Delta w = w_a - w_b$ |
| *Predictor, Eq.* (S7) *(latent space, $\mathbb{R}^{d_z}$)* | | |
| $Q$; $z$ | latent basis of dimension $d_z$ ($V$ plus within-well DMSO directions); a cell’s state | $z = Q^\top(x - m_l)$ |
| $a_d$; $\beta_l$; $s_r$ | drug effect; line effect; the row’s linear skeleton | $s_r = Q^\top\big(a_d + \beta_l + V(\hat{\Gamma} - I)V^\top(W_u - m_l)\big)$ |
| Kronecker model | kernel ridge regression over (drug, line) pairs: a baseline, and a skeleton under the SDE (V5k on the inner split; the separable variant V6 on unseen drugs, Addendum P.2) | $\hat{F} = K_{\cdot\Omega}(K_{\Omega\Omega} + \lambda I)^{-1}\bar{y}_\Omega$ of the plate-corrected shifts $S_r - V(\hat{\Gamma} - I)V^\top w_u$, kernel $K_{\mathrm{drug}}(d, d')K_{\mathrm{line}}(l, l')$ (Sec. Ext. 4, *The Kronecker model*; App. Table S49) |
| $\zeta_t$; $t$ | a simulated cell at model time $t$; $t = 0$: DMSO, $t = 1$: treated | Euler–Maruyama steps of Eq. (S7) (small time steps, each adding Gaussian noise) |
| $f$; $b_t$; $\sigma$; $B_t$ | learned drift; total drift; noise scale; Brownian motion | $b_t = s_r + f(\zeta, t)$; noise $\sigma(1 - t)\,\mathrm{d}B_t$ |

must be predicted; Sec. Ext. 3.3). It is observed only through its proxies $W_u$ and $Z_{u,-d}$ (Fig. S1) and used through a transfer shared by all drugs, (P4) below.

##### Ext. 3.1 The transfer as a plate-level bias

This subsection asks how far the plate’s shift of the DMSO wells reaches a drug well. It states the model, the instrument, the conditions, the estimator and the test behind the main paper’s Eqs. (1)–(5), and summarises the results of the test, which Sec. 5.2 of the main paper, App. A.4 and App. Table S41 give in full.

**A three-line model.** We work in the $K = 20$ principal components of the line-centred training outcomes $Y_r - m_l$, the *bridge components* (the bridge of Eq. (S3) is fitted in them), stacked as the columns of $V \in \mathbb{R}^{G \times K}$. Below, a gene-space vector $y$ stands for $V^\top y$, so $c_u, \tau_{dl} \in \mathbb{R}^K$ and $\Gamma, \Lambda \in \mathbb{R}^{K \times K}$:

$$Y_r = m_l + \tau_{dl} + \Gamma c_u + \varepsilon_r, \quad W_u = m_l + c_u + e_u, \quad Z_{u,-d} = \Lambda c_u + \nu_{u,-d}, \tag{S1}$$

with $\tau_{dl}$ the drug’s effect in the line, $\Gamma$ the transfer of the plate state to a drug well (the DMSO wells receive $c_u$ itself), $\Lambda$ the loading of the plate state on the instrument, $e_u$ the noise of the DMSO reading,

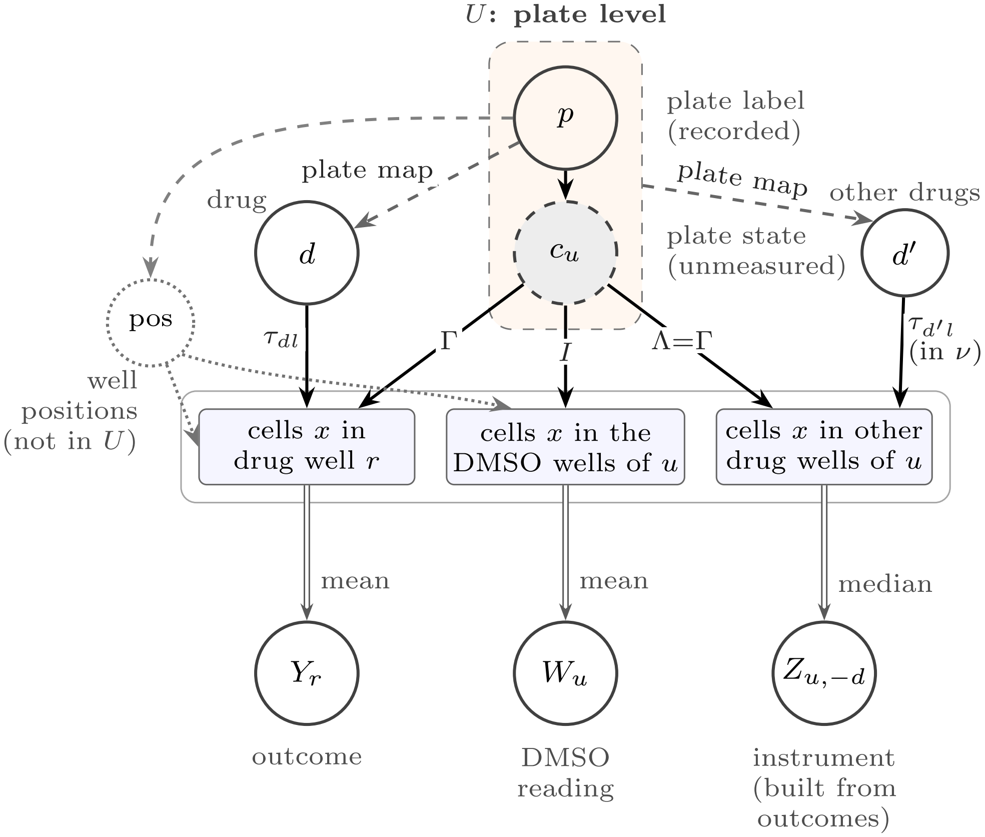


**Figure S1: The screen as a causal graph.** *Causal layer:* the plate-level confounder $U$ (shaded) holds the plate label $p$, which is recorded, and the plate state $c_u$, which is not: everything the plate shares across the wells of unit $u$. The plate map assigns drugs to plates ($p \to d$), so $d$ and the outcome share the cause $U$. *Measurement layer:* the measured, log-normalised cells $x$ of the unit fall into disjoint sets by well; the drug acts only on its own well, $c_u$ on all of them. *Summaries* (double arrows, deterministic): the outcome $Y_r$, the DMSO reading $W_u$ and the instrument $Z_{u,-d}$ (Eq. (S2); App. E relates them to proximal inference). $Z_{u,-d}$ is a deterministic function of the other drug wells' outcomes, $Z_{u,-d} = \Gamma c_u + \nu_{u,-d}$, so the other drugs $d'$ of the unit reach it through their effects $\tau_{d'l}$. The plate map places them too (dashed edge from $U$ to $d'$), so $d \leftarrow p \to d' \to Z_{u,-d}$ links the row's drug to the instrument through the plate; the pooled moment condition (M2) requires that this path carry no linear association between $Z_{u,-d}$ and the row's effect $\tau_{dl}$ (Sec. Ext. 3.1; role-by-role: App. Table S40). Edge labels are the coefficients of (S1); the dotted node pos holds the well positions: the plate map sets them too, but they differ between the wells of a unit, so they lie outside $U$. Each set of wells is read at its own position, so position effects reach the drug well and the DMSO wells separately, not through $U$ (the open path of Sec. Ext. 6.2); a position term of the DMSO wells alone enters $W_u$ but not $Y_r$; role-by-role table: App. Table S40.

$\varepsilon_r$ the drug well's noise, and $\nu_{u,-d}$ the part of the instrument not due to the plate state (the other drugs' effects and noise, given next). Under (S1), $\Lambda = \Gamma$ (shown after Eq. (S2)). DMSO subtraction reads the drug effect off the shift $Y_r - W_u = \tau_{dl} + (\Gamma - I)c_u + \varepsilon_r - e_u$; it assumes $\Gamma = I$, so that the plate state cancels, and is the best predictor only if also $e_u = 0$. The model is linear and has this form by design: it is a minimal model in which both assumptions of subtraction, full transfer ($\Gamma = I$) and an exact reading ($e_u = 0$), are separate terms that can be tested one at a time.

**What the conditions are statements about.** Every condition below concerns the joint distribution of the random variables $(d, l, \{Y_r(d')\}_{d'}, Y_r, W_u, Z_{u,-d}, U)$ of a row drawn from a line's fit rows (the training drug rows the models are fitted on; defined with Eq. (S2)), not a property of particular rows; the covariances of (M1)–(M3) are moments of this distribution, which Eq. (S5) estimates by sums over the fit rows. The distribution has several sources: the assignment of drugs to plates (the plate map, $P(d \mid U)$); the plate states, one draw per plate (held in $U$ and summarised by $c_u$); terms shared by the cells of one well (the part of the reading noise that a split of cells misses, and the one that matters for the reliability; Sec. Ext. 6.1); and the finite set of cells in each well. Well terms and cell sampling together give $e_u$ and the drug-well noise $\varepsilon_r$. Rows of one plate share its draw and enter one another's $Z$, so they are dependent draws, which is why inference treats plates as clusters. The conditions on drug assignment concern $P(d \mid U)$, which drug goes to which plate, not a choice of particular rows: they ask that this law not depend on how the drugs would respond. Selection of cells and rows (survival, the row filter) is a separate issue that these conditions do not cover (App. N).

**Conditions of the plate-level bias model.** The estimator of Eq. (S5) needs only a transfer shared by all drugs, (P4), and the moment conditions (M1)–(M3), stated with the bridge below; these are the conditions of the main paper's Sec. 3. The conditions (P0)–(P3) restate the setting in the form of proximal causal inference [Miao et al., 2018, Shi et al., 2020, Tchetgen Tchetgen et al., 2024], with the DMSO wells as the stand-in that the plate moves but no drug reaches and the other drugs' wells as a second stand-in; other sections cite them. That form needs an exclusion that fails here. $Z$ is built from the other drugs' outcomes, and the plate map places those drugs together with the row's drug, so in the pooled moments $Z$ is linked to the outcome by more than the plate state. (P2), stated given the plate, does not carry over to the pooled moments, and (M2) holds at best approximately (App. E). In these conditions, $U$ is the plate-level confounder of Fig. S1 (the plate and all it shares across the unit's wells, summarised by $c_u$). (P0) *Latent exchangeability:* $Y_r(d') \perp\!\!\!\perp d(r) \mid U, l$ for every drug $d'$, where the potential outcome $Y_r(d')$ is the expression the well would show had it received $d'$. The plate map assigns drugs to plates and to well positions, never to lines; but the well position differs between the wells of a unit and stays outside $U$ (the dotted node of Fig. S1; Sec. Ext. 6.2), so (P0) holds only up to position effects (the DMSO wells may be edge wells; App. L.1). (P1) *DMSO reading:* $W_u \perp\!\!\!\perp (d, Z_{u,-d}) \mid U$. DMSO wells receive no drug, and their cells are disjoint from the other drug wells' cells, so given $c_u$ their noise $e_u$ is independent of the instrument's noise. (P2) *Other-drug instrument:* $Z_{u,-d} \perp\!\!\!\perp Y_r \mid d, U, l$: the other drug wells relate to this well only through the plate state. It fails if neighbouring wells exchange material, or if a plate term reaches drug wells but not DMSO wells; drugs of one class sharing plates instead break the pooling condition (M2) below. (P3) *Completeness:* $\Lambda$ has full column rank ($\Lambda v \neq 0$ for every $v \neq 0$), so the instrument sees every direction of $c_u$ (App. F, Theorem S4). (P4) *A transfer shared by all drugs:* positivity ($0 < P(d \mid U) < 1$, the overlap missing above) fails by design, since each drug meets essentially one plate, so a separate bridge for each drug (the function $h$ of Eq. (S3)) is not identified even with unlimited data. Identification borrows across drugs through a bridge that is linear in $W$ with one $\Gamma$ for all drugs (the semiparametric route of App. N: the form of the bridge is fixed, the distributions are not). Because the outcome, the reading and the instrument summarise disjoint cells (the measurement layer of Fig. S1), (P1) and the noise part of (P2) hold for cell sampling by construction; terms shared by wells, such as carry-over between neighbouring wells or position effects that differ between plates, can still break them.

**How $W$ and $Z$ are built.** Both come from row $r$'s own unit, so they share its plate state $c_u$. $W_u = |\mathcal{C}_u|^{-1} \sum_{i \in \mathcal{C}_u} x_i$ averages the cells $\mathcal{C}_u$ of line $l$ in the unit's two DMSO wells (on these 96-well plates [Zhang et al., 2025], wells 94/95 on 13 of our 14 plates; 22/23 on plate 13). For a row of drug $d$,

$$Z_{u,-d} = \mathrm{med}_{r' \in \mathcal{R}_{u,-d}} \, V^\top \big( Y_{r'} - m_l \big), \tag{S2}$$

the component-wise median over $\mathcal{R}_{u,-d} = \{ r' \in \mathcal{F}_u : \ d(r') \neq d \}$, with $\mathcal{F}_u$ the unit's fit rows (training drug rows with a DMSO reading and enough cells, excluding the inner hold-out rows, a share of training rows kept aside to choose checkpoints and settings; App. Eq. (S24)). Salt forms of one compound carry different drug labels, so $\mathcal{R}_{u,-d}$ counts them as different drugs; rebuilding $Z$ without salt twins and close structural analogues leaves the development reading unchanged (App. L.1). $Z$ enters only training objectives (the bridge and the kernel moment loss of the neural models; App. P); no model takes it as an input at prediction, and no validation, test or held-out-drug row's outcome enters any $Z$. Using other observations hit by the same shock as a proxy for that shock is the Hausman-type instrument of econometrics [Hausman, 1996]; leaving the row's own drug out follows the jackknife idea [Angrist et al., 1999]. Each choice serves a condition: the same unit, so that $Z$ moves with $c_u$ (P3); the row's own well left out, so that $Z$ does not contain the row's own noise (P2); other drugs only, so that it does not contain the row's drug effect ((M2) below); centring at $m_l$, never at $W_u$, so that $Z$ does not carry the reading error $e_u$ ((M1) below); and the median, so that no single strong drug dominates $\nu_{u,-d}$. One path stays open by construction, through the well position (each location on the plate grid can add its own offset): $W$ is read at the DMSO wells' position, $Z$ and the target at other positions (Sec. Ext. 6.2).

**$Z$ is built from outcomes.** The instrument is not a separate measurement: $Z_{u,-d}$ is a deterministic function, the component-wise median, of the outcomes of the unit's other drug wells. The median is translation-equivariant ($\mathrm{med}_i(a_i + v) = \mathrm{med}_i(a_i) + v$) and these rows share $\Gamma c_u$, so under Eq. (S1) $Z_{u,-d} = \Gamma c_u + \nu_{u,-d}$, with $\nu_{u,-d} = \mathrm{med}_{r' \in \mathcal{R}_{u,-d}}(\tau_{d(r')l} + \varepsilon_{r'})$, the median of the other drugs' effects plus their well noise. The edges $\tau_{d'l} \to Z_{u,-d}$ are therefore part of the graph (Fig. S1). They do not bias $\hat{\Gamma}$ unless (a) $\nu_{u,-d}$ varies across plates: $Z$ then carries plate signal that $W$ lacks, which with few plates need not average out in the moments of Eq. (S5) and weakens the instrument, so it can bias $\hat{\Gamma}$; or (b) $\nu_{u,-d}$ is correlated with the row's own effect $\tau_{dl}$, for example because drugs of one class share a library (a set of drugs plated together at several doses; App. M), a failure of (M2) below. Both routes pass through the plate map, which places the other drugs as well as the row's own (the dashed edge into $d'$ in Fig. S1): the path $d \leftarrow p \to d' \to Z_{u,-d}$ is open in the pooled moments, which do not condition on the plate. The development libraries do group drugs by mechanism-of-action class (App. M). A class-excluded instrument, which rebuilds $Z_{u,-d}$ from the other drugs of other classes only, checks (b) (post hoc, reading rules frozen before the run; App. M); it closes only the within-class part of that path, not an association through the other strong drugs that a plate's library also holds. The check's result, post hoc, is that the within-class part of this route is small at this precision, though detectable for the trace summaries against a placebo that removes as many drugs at random (App. M, summarised in App. A.4). On L1000 the check is weak, because few compounds of a row's class share its plate. With 6 plates and coarse classes, only a large class effect would move the transfer by a standard error. The plate-pair evaluation of Sec. Ext. 6.1, with truth $D = Y_{r_a} - Y_{r_b}$ (Sec. Ext. 3.2), does not pass through $Z$ and needs neither (M2) nor the other conditions of this section; only the reading of $\hat{\Gamma}$ as the transfer does.

**The bridge.** With the shift $S_r = Y_r - W_u$, an outcome bridge $h$ turns the DMSO reading into the plate's contribution to the shift and solves the moment condition (once the drug effect and $h(W_u)$ are removed, nothing left in the shift can be predicted from the instrument)

$$\mathbb{E}\big[S_r - \tau_{dl} - h(W_u) \,\big|\, Z_{u,-d}\big] = 0, \qquad \tau_{dl} = \mathbb{E}\big[S_r - h(W_u) \mid d, l\big]. \tag{S3}$$

Under (S1) the linear bridge $h(W) = (\Gamma - I)(W - m_l)$ solves it. For a drug on one plate the second equation alone leaves $h$ unidentified; the estimator below pools the moment over drugs, which needs (P4) and (M2). *The shift.* With the line-centred reading $w_u = W_u - m_l = c_u + e_u$, so that $c_u = w_u - e_u$,

$$\begin{aligned} S_r = Y_r - W_u &= \tau_{dl} + (\Gamma - I)\, c_u + \varepsilon_r - e_u \\ &= \tau_{dl} + (\Gamma - I)\, w_u + \eta_r, \qquad \eta_r = \varepsilon_r - \Gamma e_u, \end{aligned} \tag{S4}$$

written in the observed reading $w_u$ rather than the unobserved $c_u$, so that the regression error $\eta_r$ shows where the reading noise $e_u$ enters. *Why least squares fails.* Write $\Sigma_c = \mathrm{Cov}(c_u)$ and $\Sigma_u = \mathrm{Cov}(e_u)$, and assume (A) *Independence of plate state and reading noise:* $c_u \perp\!\!\!\perp e_u$, with $\mathbb{E}c_u = \mathbb{E}e_u = 0$ after line centring; for the two units $a, b$ of a plate pair (Sec. Ext. 3.2), $(c_a, e_a) \perp\!\!\!\perp (c_b, e_b)$, and the drug wells' noise $\xi$ satisfies $\xi \perp\!\!\!\perp (c_a, c_b, e_a, e_b)$. The noise $e_u$ comes from which cells and wells were sampled, so $\Sigma_u$ may depend on the unit's cell and well counts (the estimate $\hat{\Sigma}_u$ of Sec. Ext. 3.2 is unit-specific); (A) says that, given those counts, the noise does not depend on the plate state. It gives $\mathrm{Cov}(w_u) = \Sigma_c + \Sigma_u$ and $\mathrm{Cov}(c_u, w_u) = \Sigma_c$, with no cross term, so $\Sigma_c(\Sigma_c + \Sigma_u)^{-1} w_u$ is the best linear predictor of $c_u$, and with Gaussian $c_u$ and $e_u$ also $\mathbb{E}[c_u \mid w_u]$, which Prop. S1(iii) needs. The moments below and Prop. S1(i), (ii) and (iv) need only that $c_u, e_u, \varepsilon_r$ and $\tau_{dl}$ be mutually uncorrelated; (A) is the stronger assumption used for (iii) and for the shrink of Sec. Ext. 3.2. The regressor $w_u$ and the error $\eta_r$ share the reading noise, $\mathrm{Cov}(\eta_r, w_u) = -\Gamma\Sigma_u \neq 0$, so least squares of $S_r$ on $w_u$ converges to $\Gamma\Sigma_c(\Sigma_c + \Sigma_u)^{-1} - I$: $\Gamma$ is attenuated toward zero (regression dilution). *Assumptions.* Moments of the distribution above, within each line (Eq. (S5) replaces them by sums over the fit rows): (M1) $\mathrm{Cov}(Z_{u,-d}, e_u) = 0$ and $\mathrm{Cov}(Z_{u,-d}, \varepsilon_r) = 0$: the instrument summarises cells disjoint from the DMSO wells and from well $r$, and is centred at $m_l$, never at $W_u$ [(P1) and the noise part of (P2)]; (M2) $\mathrm{Cov}(Z_{u,-d}, \tau_{dl}) = 0$: a plate's drugs are not chosen by their effect, so neither the plate state that the instrument sees nor the median of the other drugs' effects in $\nu_{u,-d}$ is related to the effect of the row's drug [the pooling condition that (P4) needs]. Drug strength measured outside Tahoe (PRISM [Corsello et al., 2020] and GDSC [Yang et al., 2013] potency) does not depend on a well's sample order or position, but the libraries group drugs by mechanism-of-action class, so the median of the other drugs' effects can carry class information; this is how (M2) can fail (App. M); (M3) $\mathrm{Cov}(w_u, Z_{u,-d})$ is invertible; by (M1), and if also $\mathrm{Cov}(c_u, \nu_{u,-d}) = 0$, it equals $\Sigma_c \Lambda^\top$, which needs $\Sigma_c$ of full rank as well as (P3). *Derivation.* Centre every quantity within its line (a tilde: $\tilde{a}_r = a_r - \bar{a}_l$, with $\bar{a}_l$ the mean of $a$ over the line's fit rows; this removes $m_l$ and the line mean of $\tau_{dl}$), multiply (S4) on the right by $\tilde{Z}_{u,-d}^\top$ and take expectations. By (M1) and (M2) the error term vanishes,

$$\mathbb{E}\big[\tilde{S}_r \tilde{Z}_{u,-d}^\top\big] = (\Gamma - I)\,\mathbb{E}\big[\tilde{w}_u \tilde{Z}_{u,-d}^\top\big] + \underbrace{\mathbb{E}\big[(\tilde{\tau}_{dl} + \tilde{\eta}_r)\tilde{Z}_{u,-d}^\top\big]}_{=0},$$

and by (M3) $\Gamma = I + \mathbb{E}[\tilde{S}\tilde{Z}^\top]\,\mathbb{E}[\tilde{w}\tilde{Z}^\top]^{-1}$. Replacing the expectations by sums over the $n$ fit rows, stacked as the rows of $\tilde{S}, \tilde{W}, \tilde{Z} \in \mathbb{R}^{n \times K}$,

$$\hat{\Gamma} = I + \tilde{S}^\top \tilde{Z}\,\big(\tilde{W}^\top \tilde{Z}\big)^{-1}, \tag{S5}$$

which is two-stage least squares (2SLS) with $Z$ as instrument for $W$ (first predict the reading from the instrument, which keeps only the part of the reading that moves with $c_u$; then regress the shift on that prediction, so the reading noise drops out), with as many instruments as components. Rows of a plate are dependent through the plate, so under (M1)–(M3) and (P4) $\hat{\Gamma}$ is consistent as the number of plates grows, not as the number of rows $n$ grows. App. P writes its two stages and the ridges: the predictors add a ridge toward $\Gamma = I$ (a penalty that pulls $\hat{\Gamma}$ toward $I$ where the data say little), and the neural bridge replaces $h$ by a set encoder of the unit's DMSO cells, fitted by the kernel maximum-moment restriction [Zhang et al., 2023] (App. V). “Just subtract DMSO” is the restriction $\Gamma = I$.

**Testing $\Gamma = I$ at the plate level.** With 6 development and 8 new plates we cannot lean on the many-plate limit: inference rests on the realised plates, each one draw of the plate states above, and the test treats each plate as a cluster. We use a pair of scalar summaries of the transfer (Table S1): $\hat{\rho}_{\mathrm{2SLS}}$, the two-stage least-squares estimate of $\rho$ in the scalar family $\Gamma = \rho I$, which the test below concerns; and $\hat{\rho}_{\mathrm{tr}} = \mathrm{tr}\,\hat{\Gamma}/K$, the mean diagonal of the free bridge (S5) (the unrestricted $K \times K$ estimate, without a ridge toward $I$), which scales the target-free correction of Sec. Ext. 6.1. For each candidate $\rho$, the Anderson–Rubin-type test [Anderson and Rubin, 1949] asks whether the residual shift $\tilde{S}_r - (\rho - 1)\tilde{w}_u$ is still correlated with the instrument. Its answer stays valid however weakly the instrument moves with the reading, asymptotically in the number of plates; its size (the rate of false rejections when the null holds) is not verified at this design. Its $p$-value comes from a wild bootstrap that gives each plate's contribution a random weight [Cameron et al., 2008, MacKinnon and Webb, 2017], and the values of $\rho$ that it does not reject form the confidence set (details: App. L.1). On the development plates $\hat{\rho}_{\mathrm{2SLS}} = 0.719$, with 95% set [0.585, 1.540] and $p = 0.146$ for $\Gamma = I$; on the new plates $\hat{\rho}_{\mathrm{2SLS}} = 0.727$, set [0.710, 1.165], $p = 0.089$: inconclusive at this design, so by the decision rule of the revised protocol R2.0, $\Gamma = I$ is not rejected at the plate level. R2.0 and R2.b belong to the revision of the pre-registration written on 2026-11-01, after the new-plate prediction results had been read (Sec. Ext. 5). R2.0 made the plate the unit of inference for every claim. R2.b registered this test on the new plates before any test of $\Gamma = I$ was computed there. The $p$-value at $\rho = 1$ tests all $K^2$ restrictions of $\Gamma = I$ at once; the confidence set is for $\rho$ within the scalar family, and it depends on the centring (if the data are also centred within each connected component of the graph that links drugs to their plates, no $\rho$ of the grid is rejected on the development plates, so the set is uninformative; App. Table S41). A reading of one restriction is sharper: under $\Gamma = I$ both $\rho_{\mathrm{2SLS}}$ and the trace moment $\mathrm{tr}(\tilde{Z}^\top \tilde{Y})/\,\mathrm{tr}(\tilde{Z}^\top \tilde{W})$, with $\tilde{Y}$ the centred outcomes stacked like $\tilde{W}$, equal 1, whether or not $\Gamma$ is scalar. Read post hoc with the leave-one-plate-out jackknife of Sec. Ext. 5, $\hat{\rho}_{\mathrm{2SLS}}$ lies below 1 on the development plates and is resolved there at the plate level (0.719, calibrated $p = 0.0092$). A similar value recurs on the new plates (0.727), unresolved there after Holm's adjustment over the one-restriction readings computed there, none designated in advance ($p = 0.103$); the trace moment and $\hat{\rho}_{\mathrm{tr}}$ are not resolved on the new plates. The tests differ in the number of restrictions they test; the registered test decides, and the one-restriction reading is a post hoc lead. On the exploratory union of the 14 plates every scalar transfer, $\Gamma = I$ included, is rejected ($p = 0.0058$). Either $\Gamma$ is not scalar, or the other-drug effects in $Z$ depend on dose or drug class, a failure of (M2) that App. M examines; the design cannot tell which. Every reading, with its calibration, the centring checks and the drug-clustered $p$, is in App. Table S41 and App. L.1. The proxy-free evidence on plain subtraction is therefore the plate pairs of Sec. Ext. 6.1.

**Sources of variation.** Which sources of variation matter is measured on the DMSO wells, where no drug acts (App. N.3): summed over genes (median over lines), the variance of a line's well mean is 16.0 between plates and 8.06 between wells of one plate; of the latter, cell sampling (the noise of averaging a finite number of cells) is 65% and the fixed well position about 23%. The plate is the largest term (the bias treated in this subsection), and a two-well reading is noisy (the noise of Sec. Ext. 3.2).

**What $\hat{\Gamma}$ compares (a conditional reading).** The plate state $c_u$ is defined on the DMSO wells' scale ($W_u = m_l + c_u + e_u$), so $\Gamma$ compares drug wells with DMSO wells as the plate map places them, not drug with solvent as such. Suppose the DMSO wells sit at the plate edge (their well indices suggest it, but no public well map gives rows and columns; App. L.1) and take up the plate state of the interior wells, $c_u^{\mathrm{int}}$, with a gain $\gamma_{\mathrm{e}}$ ($\gamma_{\mathrm{e}} > 1$ if edge wells respond more): $W_u = m_l + \gamma_{\mathrm{e}} c_u^{\mathrm{int}} + e_u$ and $Y_r = m_l + \tau_{dl} + \Gamma_{\mathrm{int}} c_u^{\mathrm{int}} + \varepsilon_r$. Then $c_u = \gamma_{\mathrm{e}} c_u^{\mathrm{int}}$, and the transfer the bridge estimates is $\Gamma = \Gamma_{\mathrm{int}}/\gamma_{\mathrm{e}}$: a drug well that takes up the plate exactly as an interior DMSO well would ($\Gamma_{\mathrm{int}} = I$) still gives $\hat{\rho} \approx 1/\gamma_{\mathrm{e}}$, below 1 when $\gamma_{\mathrm{e}} > 1$, which then measures edge against interior rather than drug against solvent. An edge term of the DMSO wells that does not scale with the plate state is instead the DMSO-only term $\phi_u$ of App. G: it leaves $\hat{\Gamma}$ unchanged and inflates the reliability (Sec. Ext. 3.3; a post hoc bound on it is inconclusive, Sec. Ext. 6.1). No plate of the screen has DMSO wells known to be interior, so neither reading can be tested, but descriptive facts bear on them (post hoc, development plates). Let $\rho_{\mathrm{DMSO}} = \mathrm{tr}\,\widehat{\mathrm{Cov}}(Y_r, W_u)/\,\mathrm{tr}\,\widehat{\mathrm{Cov}}(W_u^{(1)}, W_u^{(2)})$, the drug wells' covariance with the reading over the covariance of the unit's two DMSO well means (Sec. Ext. 3.2). Plate 13 is the only plate whose DMSO wells sit at wells 22/23 rather than 94/95. It reads near full transfer ($\rho_{\mathrm{DMSO}} = 1.111$, trace moment 1.013) against 0.525 to 0.780 and 0.676 to 0.889 on the other 5 plates, as the edge reading predicts if its DMSO wells are interior. But it is one plate, with the smallest plate variance and the least reliable DMSO reading (App. J.3). The drugs whose wells differ least from DMSO wells (the lowest tenth of an activity score: for drug $d$ and line $l$, the median over training units of the squared shift $\|Y_r - W_u\|^2$ weighted by the inverse of its noise covariance, a Mahalanobis distance) point the other way: $\hat{\rho}_{\mathrm{2SLS}} = 0.922$ (set [0.445, 1.415]) against 0.719 for all drugs, whereas an edge gain scales every drug alike; this leans toward a transfer, or other-drug effects in $Z$, that depend on drug activity, which strains (P4) or (M2). Neither fact supports a causal claim. The first points to a layout remedy, controls scattered over the plate rather than on its edge [Lundholt et al., 2003, Mpindi et al., 2015]; the second points instead to a dependence on drug activity, a strain on (P4) or (M2) that no layout removes.

#### Ext. 3.2 Identification is not prediction

This subsection asks why the reading is shrunk before the transfer is applied, and when subtraction helps. It states Proposition S1, behind the main paper's Eq. (6) and the plate-pair Eqs. (S8)–(S11) of App. A.1, and the steps of the denoising estimator.

The bridge is correct *given the plate state* $c_u$, which a predictor never sees; it sees the noisy reading $w_u = c_u + e_u$, with $\mathrm{Cov}(c_u) = \Sigma_c$ and $\mathrm{Cov}(e_u) = \Sigma_u$, and under (A) (Sec. Ext. 3.1: $c_u \perp\!\!\!\perp e_u$, and for a plate pair $(c_a, e_a) \perp\!\!\!\perp (c_b, e_b)$ and $\xi \perp\!\!\!\perp (c_a, c_b, e_a, e_b)$) $\mathrm{Cov}(w_u) = \Sigma_c + \Sigma_u$ and $\mathrm{Cov}(c_u, w_u) = \Sigma_c$. For two units $a, b$ of one line that carry the same drug at the same dose, in rows $r_a, r_b$, the plate-pair target is $\Delta y = Y_{r_a} - Y_{r_b} = \Gamma(c_a - c_b) + \xi$: the drug effect cancels, $\xi = \varepsilon_{r_a} - \varepsilon_{r_b}$ is the drug wells' noise, and $\Delta y$ is the difference $D$ that Sec. Ext. 5 scores, in bridge coordinates.

**Proposition S1** (shrink before the transfer; when subtraction helps)**.** *Assume that* $c_a, c_b, e_a, e_b, \xi$ *are mutually uncorrelated with mean zero (implied by (A)), with* $\mathrm{Cov}(c_a) = \mathrm{Cov}(c_b) = \Sigma_c$ *and* $\mathrm{Cov}(e_a) = \mathrm{Cov}(e_b) = \Sigma_u$*, and that an instrument* $Z$ *is uncorrelated with* $(e_a, e_b, \xi)$ *and has a square, invertible covariance with* $c_a - c_b$*. (i)* Identification: *the IV (instrumental-variable) coefficient of* $\Delta y$ *on the reading difference* $\Delta w = w_a - w_b$*,* $\mathrm{Cov}(\Delta y, Z)\,\mathrm{Cov}(\Delta w, Z)^{-1}$*, is* $\Gamma$*, whatever the noise. This pair version needs no (M2), because the drug cancels in* $\Delta y$*; the* $\hat{\Gamma}$ *used below comes from the row estimator* (S5)*, which needs (M2) and (P4), because the drug does not cancel within a row. (ii)* Prediction: *the best linear predictor of* $\Delta y$ *from* $\Delta w$ *(the linear map* $A\Delta w$ *with the smallest* $\mathbb{E}\|\Delta y - A\Delta w\|^2$*) is* $\Gamma\Sigma_c(\Sigma_c + \Sigma_u)^{-1}\Delta w$ *(with* $\Sigma_c + \Sigma_u$ *invertible); for a scalar transfer* $\Gamma = \rho I$ *and isotropic covariances* $\Sigma_c = \sigma_c^2 I$*,* $\Sigma_u = \sigma_u^2 I$ *it is* $\rho R\,\Delta w$ *with reliability* $R = \sigma_c^2/(\sigma_c^2 + \sigma_u^2)$*, the share of the reading's variance that is plate state. (iii)* General prior: *under (A), if each unit's noise is Gaussian,* $e \sim N(0, \Sigma_u)$*, whatever the distribution of* $c$*, then* $\mathbb{E}[c \mid w] = w + \Sigma_u \nabla_w \log \pi(w)$*, with* $\pi$ *the density of the readings (Tweedie's formula [Efron, 2011]); for Gaussian* $c$ *this is* $\Sigma_c(\Sigma_c + \Sigma_u)^{-1} w$*. With the pair part of (A),* $(c_a, e_a) \perp\!\!\!\perp (c_b, e_b)$ *and* $\xi \perp\!\!\!\perp (c_a, c_b, e_a, e_b)$*,* $\Gamma\mathbb{E}[c_a \mid w_a] - \Gamma\mathbb{E}[c_b \mid w_b]$ *is the Bayes predictor* $\mathbb{E}[\Delta y \mid w_a, w_b]$*. (iv)* Subtraction against no correction: *subtraction (*$\Delta w$*) has a* *lower expected squared error than no correction ($0$) if and only if the best scalar multiple of $\Delta w$, $\kappa^* = \mathbb{E}\langle \Delta y, \Delta w\rangle / \mathbb{E}\|\Delta w\|^2 = \operatorname{tr}(\Gamma\Sigma_c)/\operatorname{tr}(\Sigma_c + \Sigma_u)$, exceeds $1/2$. For $\Gamma = \rho I$, with any $\Sigma_c$ and $\Sigma_u$ (isotropy is not needed), this is $\operatorname{tr}\Sigma_u/\operatorname{tr}\Sigma_c < 2\rho - 1$, that is $1/R - 1 < 2\rho - 1$ with the trace reliability $R = \operatorname{tr}\Sigma_c/\operatorname{tr}(\Sigma_c + \Sigma_u)$; in the isotropic case of (ii), $\sigma_u^2/\sigma_c^2 < 2\rho - 1$.*

Part (iv) is the main paper's sign rule (Sec. 4; Eq. (S10) of App. A.1). The main paper's bound on any gain over subtraction, Eq. (S11), follows from the same decomposition, and App. I proves it with the proposition. The proposition takes the two units' plate states as uncorrelated, which holds only approximately: the states are measured from the line's mean over its $N_p$ realised plates, which induces $\operatorname{Cov}(c_a, c_b) \approx -\Sigma_c/(N_p - 1)$, and two plates of one processing batch share that batch's state; (i) and (ii) then hold with $\operatorname{Cov}(\Delta c)$ and $\operatorname{Cov}(\Delta e)$ in place of $2\Sigma_c$ and $2\Sigma_u$ (App. I), so the reliability that matters for a plate pair is that of the difference. The instrument removes regression dilution from $\hat{\Gamma}$; the predictor must put it back [Fuller, 1987, Carroll et al., 2006]. The resulting *denoised plate term* of unit $u$, in bridge coordinates, is

$$\hat{g}_u = \hat{\Gamma}\,\hat{\Sigma}_c\big(\hat{\Sigma}_c + \hat{\Sigma}_u\big)^{-1}\big(W_u - \hat{m}_l\big), \tag{S6}$$

with $\hat{m}_l$ the line's mean DMSO reading (the estimate of $m_l$), $\hat{\Sigma}_c, \hat{\Sigma}_u$ the estimates of steps (b)–(c) below and $\hat{\Gamma}$ from (S5); a plate difference is predicted by $\hat{g}_a - \hat{g}_b$, the *identify-then-denoise* correction. The reading is shrunk before $\hat{\Gamma}$ is applied because $\hat{\Gamma}$ is the slope on the true plate state, whereas a predictor sees only the noisy reading: by Prop. S1(ii) the best linear predictor applies $\Gamma$ to the best linear estimate of $c_u$, not to the reading itself. Denoising uses no target and runs in steps (estimator: App. A.1; the follow-ups that led to the well-level noise: App. V). (a) *Reading.* $w_u = W_u - \hat{m}_l = c_u + e_u$: the plate state plus the noise of a reading from two wells. (b) *Noise.* $\hat{\Sigma}_u = f_u\hat{T}_l + \hat{S}_u/n_u$, the covariance of $e_u$, from the unit's own DMSO data: $\hat{T}_l$ is the between-well covariance (the spread of a DMSO well mean around its unit's mean beyond cell sampling), pooled within line $l$; $\hat{S}_u$ the covariance of the unit's DMSO cells within a well; $n_u$ their number; and $f_u = \sum_j (n_j/n_u)^2$ over the unit's wells ($f_u = 1/2$ for two wells of equal size; App. F). Prop. S1 takes one $\Sigma_u$ for both units; here each unit has its own. (c) *Signal.* $\hat{\Sigma}_c$, the covariance of $c_u$, from the unit's two DMSO wells used as halves (split wells, not split cells; Sec. Ext. 6.1): with well means $W_u^{(1)} = m_l + c_u + e_u^{(1)}$ and $W_u^{(2)} = m_l + c_u + e_u^{(2)}$, and $e_u^{(1)}, e_u^{(2)}$ uncorrelated with each other and with $c_u$, the cross-covariance of the two DMSO wells, pooled within the line, is $\operatorname{Cov}(W_u^{(1)}, W_u^{(2)}) = \Sigma_c$; noise independent between the wells does not enter it. (d) *Shrink.* $\hat{c}_u = \hat{\Sigma}_c(\hat{\Sigma}_c + \hat{\Sigma}_u)^{-1} w_u$, the best linear predictor of $c_u$ under (A), and the posterior mean of $c_u$ given the reading under (A) with the Gaussian prior $c_u \sim N(0, \Sigma_c)$ and noise $e_u \sim N(0, \Sigma_u)$: directions where the noise is large relative to the signal are pulled toward the line mean, the others are kept; then $\hat{g}_u = \hat{\Gamma}\hat{c}_u$, which is (S6). This matrix Wiener filter is the Gaussian case of Tweedie's formula (Sec. Ext. 2); the general form, the cost of skipping the denoiser and the reliability step are in App. F.1 and Prop. S5; proofs in App. I.

##### Ext. 3.3 What the instrument adds to a mixed model

This subsection extends the main paper's Sec. 3 with a comparison that it does not make: what the instrument fit adds over a standard mixed-model fit.

If $c_u$ is treated as a random effect (a per-unit offset drawn with covariance $\Sigma_c$ rather than a free parameter), (S1) is a linear mixed model with a random intercept per unit that loads with $I$ on the DMSO wells and with $\Gamma$ on the drug wells, and (S6) is its best linear predictor of the plate term from the DMSO reading alone [Robinson, 1991]. Given $(\Gamma, \Sigma_c, \Sigma_u)$ the predictors coincide; they differ in the information each uses to learn these quantities (derivations in App. G). *Where $\Gamma$ comes from.* A likelihood fit (REML, restricted maximum likelihood, the standard fit of a mixed model's covariances) with random drug effects (uncorrelated with $c_u$ and across drugs) pools a pair of moments: drug wells against DMSO wells, $\operatorname{Cov}(Y_r, W_u) = \Gamma\Sigma_c$, and drug wells against each other, $\operatorname{Cov}(Y_r, Y_{r'}) = \Gamma\Sigma_c\Gamma^\top$, which is the proximal moment with $Z = Y_{r'}$. A unit has many drug wells and few DMSO wells, so the REML fit and the instrument fit learn $\Gamma$ from nearly the same information. With fixed drug effects only drugs repeated on several plates carry information, and inverse-probability weighting by $1/P(d \mid U)$ is undefined for the others (no overlap). The instrument (2SLS) fit differs in what it leaves out: $\hat{\Gamma}$ uses only covariances with the other drug wells ($Z$), the reliability only the DMSO wells. A plate-varying term in the DMSO wells alone that does not scale with $c_u$ then cannot move $\hat{\Gamma}$, though it inflates the reliability (one that scales with $c_u$, such as the edge gain of Sec. Ext. 3.1, rescales $\hat{\Gamma}$ instead); a plate term that reaches drug wells but not DMSO wells moves both fits (assuming the extra term is uncorrelated with $c_u$ and the noise; App. G). *Identification and prediction kept apart.* For prediction alone, the mixed-model plug-in $\mathrm{Cov}(Y_r, W_u)\,\mathrm{Var}(W_u)^{-1}$, with estimated covariances put into the formula, is the best linear predictor from the reading: it equals $\Gamma\Sigma_c(\Sigma_c + \Sigma_u)^{-1}$, the attenuated slope to which least squares of the drug-well outcome $Y_r$ on the DMSO reading converges (Sec. Ext. 3.1 gives it for the shift, minus $I$), so a predictor wants the attenuated slope and needs no identification. The fitted scalar, $\hat{\kappa}\times$DMSO, which predicts $\Delta y$ by $\hat{\kappa}\,\Delta w$ with a least-squares slope $\hat{\kappa} = \sum\langle\Delta w, \Delta y\rangle / \sum\|\Delta w\|^2$ fitted on the development plate pairs of the other cross-validation folds (frozen for the new plates; App. V), ties identify-then-denoise on the new plates under the registered summary (Fig. S2). Post hoc, under the ratio of summed errors, it errs less (Sec. Ext. 6.1). Unlike the plug-in, it uses plate-pair targets. What the separation buys is auditability rather than a lower error: $\Gamma$ can be tested against $I$ on its own, and the reliability is measured on DMSO wells without any target, under the conditions above.

### Ext. 4 The Stochastic Predictor

This section specifies the stochastic predictor of the main paper's Sec. 5.4, Eq. (19): its linear skeleton, its drift network, its losses and the variants scored in Secs. Ext. 6.5–Ext. 6.7 and App. A.6. It applies a ridge transfer to the raw DMSO reading, not to the denoised one, so its results do not test identify-then-denoise.

**A transport model on top of the bridge.** Our model, a latent transport model, builds on the linear bridge: a stochastic differential equation (SDE) in a latent space carries the unit's control cells to predicted treated cells. Each training DMSO cell of the unit is placed in a 50-dimensional basis $Q = [V, V_\perp]$ with orthonormal columns, the 20 bridge components $V$ plus 30 components $V_\perp$ of within-well DMSO variation (the main directions in which DMSO cells of a well differ from their well mean, orthogonal to $V$), and moved by

$$
\begin{aligned}
\mathrm{d}\zeta_t &= b_t(\zeta_t)\,\mathrm{d}t + \sigma(1-t)\,\mathrm{d}B_t, \\
b_t(\zeta) &= s_r + f(\zeta, t), \qquad s_r = Q^\top\big(a_d + \beta_l + V(\hat{\Gamma} - I)V^\top w_u\big),
\end{aligned}
\tag{S7}
$$

where $\zeta_t$ is a cell's latent state at model time $t \in [0, 1]$ (a DMSO cell with expression $x$ starts at $\zeta_0 = Q^\top(x - m_l)$; treated cells are read at $t = 1$), $B_t$ a Brownian motion (independent Gaussian increments $\mathrm{d}B_t$ with covariance $\mathrm{d}t\,I$) and $\sigma$ a constant noise scale, damped by $1 - t$ so that the noise vanishes at the read-out; the end points are decoded back to genes, $\hat{x} = m_l + Q\zeta_1$. Starting from the unit's DMSO cells assumes that, before the drug, the cells of line $l$ in the drug well look like the unit's DMSO cells: same line, same plate state $c_u$, up to well-to-well noise and the well position, which lies outside $c_u$ (Sec. Ext. 6.2). The *skeleton* $s_r$ is the linear model written in the basis $Q$: the drug effect $a_d$ and the line effect $\beta_l$ of an additive fit $S_r - V(\hat{\Gamma} - I)V^\top w_u \approx a_d + \beta_l$ on the fit rows, plus the linear bridge correction $V(\hat{\Gamma} - I)V^\top w_u$ (in the span of the bridge components; here, unlike in Sec. Ext. 3.1, $S_r$, $w_u$, $a_d$ and $\beta_l$ stay gene vectors), with $\hat{\Gamma}$ the two-stage estimate of Eq. (S5) computed with a ridge toward $I$ (below). A row's predicted shift $\hat{\Delta}_r$ is the gene-space skeleton $a_d + \beta_l + V(\hat{\Gamma} - I)V^\top w_u$ plus what the simulation adds beyond $s_r$ in the basis, so the part of the skeleton outside the span of $Q$ is kept (App. P). The predictor departs here from Sec. Ext. 3.1 and Sec. Ext. 3.2 in two ways. Its $\hat{\Gamma}$ is computed with a ridge toward $I$ (weight in App. P), so it is not the free bridge estimate of the plate-pair comparison (App. Table S35); and the bridge is applied to the raw reading $w_u$, not to the denoised reading $\hat{c}_u$ of step (d) in Sec. Ext. 3.2. The predictor therefore does not use the identified and denoised plate term as it stands. Swapping in the denoised term was tried only in exploratory runs, which changed the bridge and the denoising at the same time (App. V). With $f = 0$ the drift is the constant $s_r$, so the mean cell moves by exactly $s_r$, the linear prediction of the shift $S_r$ in Eq. (S4); the network $f$ adds what a constant shift cannot express, such as cells in different states moving differently. One network $f(\zeta, t) = f_\theta(\zeta, t;\, d, Q^\top a_d, l, s_r, \mathrm{ctx}_u)$, with trainable parameters $\theta$, learns the drift. It sees the drug (an embedding of its chemical structure and protein targets), its measured signature (its skeleton effect in the basis, $Q^\top a_d$), the line, the skeleton, and a summary $\mathrm{ctx}_u$ of the unit's DMSO cells made by a set transformer [Lee et al., 2019] (a network that reads a set of cells in any order and returns a vector of fixed length). It is trained with the following losses (App. Q). (i) *Bridge matching* [Shi et al., 2023, Tong et al., 2024], which needs no simulation. Each DMSO cell $z_0$ of the unit is paired with a treated cell $z_1$ of the row by optimal transport (the pairing with the smallest total squared distance). A Brownian bridge (a random path pinned at both ends; unrelated to the bridge $h$ of Sec. Ext. 3.1), $z_t = (1-t)z_0 + tz_1 + \sigma\sqrt{t(1-t)}\,\epsilon$ with a fresh $\epsilon \sim N(0, I)$, is drawn between them. The drift is fitted to the velocity that would finish the path, by minimising $\mathbb{E}\|b_t(z_t) - (z_1 - z_t)/(1-t)\|^2$. This bridge has the constant noise scale $\sigma$, while the simulator of Eq. (S7) anneals it to $\sigma(1-t)$, so the drift is fitted on paths that are not draws of the model's own process. We did not ablate this mismatch on the rows of Table S6; the noise variants of App. T (unseen drugs, post hoc) change the noise together with the training bridge and other parts, so they do not isolate it. (ii) *Terminal losses*: the simulated cells at $t = 1$ must match the row's observed treated cells, as measured by the maximum mean discrepancy (MMD, defined below) and by the energy distance $\mathrm{ED}(P_1, P_2) = \mathbb{E}\|X - Y\| + \mathbb{E}\|X' - Y'\| - \mathbb{E}\|X - X'\| - \mathbb{E}\|Y - Y'\|$ for independent $X, X' \sim P_1$ and $Y, Y' \sim P_2$ [Gretton et al., 2012, Székely and Rizzo, 2013]; both are zero only when the two clouds have the same distribution, and both see their shape, not only their means; unlike the MMD, the energy distance needs no kernel width. (iii) A *DMSO-null loss*: without a drug the cells must stay put; half of the unit's DMSO cells, moved with the drug inputs off and $s_r = 0$, must land on the other half. (iv) A *far-field loss*: far from the data the drift must point back toward the data (a dissipativity condition; App. H.6, Prop. S13). (v) A *kernel moment loss on the instrument* (the kernel proximal moment loss of the registered runs; App. W.1): the error of the row's predicted mean must average to zero given $Z_{u,-d}$, the bridge condition (S3) in kernel form [Zhang et al., 2023]; it inherits the instrument's leak (Sec. Ext. 3.1). The training loss is the bridge-matching loss of (i) plus the terms (ii)–(v), each weighted once at initialisation toward the scale of the first (weights clipped to a fixed range; App. Eq. (S25)).

**What the terminal losses fit.** With a kernel $k$ (a similarity between cell states; we use Gaussian kernels, App. Q) and $\mathcal{H}$ the space of smooth test functions it generates (its reproducing-kernel Hilbert space), the maximum mean discrepancy

$$\mathrm{MMD}_k(P_1, P_2) = \sup_{\|\varphi\|_{\mathcal{H}} \leq 1} \left|\mathbb{E}_{P_1}\varphi - \mathbb{E}_{P_2}\varphi\right|$$

is the largest difference in average that a test function of unit size can see between $P_1$ and $P_2$, zero only when $P_1 = P_2$. The terminal and DMSO-null losses constrain where the paths end, not the paths themselves: read as the weak form of the Fokker–Planck equation (the law of how the cloud of cells moves under the SDE), the weak-form residual equals the terminal MMD, and the energy-distance and DMSO-null terms are not covered (App. H.4). The model is therefore terminal distribution matching with a stochastic transport map; it has the Langevin form (a drift plus Brownian noise) only in part, since its drift is a network rather than the gradient of an energy (Sec. Ext. 2). Tahoe has one read-out time, so $t$ is model time (an internal clock from control to read-out, not hours after dosing) and the drift is not identified [Weinreb et al., 2018]: many drifts reach the same end point. We still use an SDE rather than a network that outputs the treated mean directly: it predicts a cell distribution from the unit's own control cells (so the plate enters through them), the DMSO-null condition constrains where control cells end when no drug acts, and the same model takes time courses where a screen has them. The deep-learning predictors of Table S6 (CPA, scGen, State), which have no dynamics, give one comparison for this choice, though they differ from ours in more than the SDE.

**Variants and unseen-drug skeletons.** App. Table S49 states what each variant changes: most change one part of the model above, but the separable variant also runs on the neural-bridge skeleton, and R7 changes both the learning-rate schedule and the length of training. Our model in Table S6 uses the skeleton $s_r$ of Eq. (S7): the two-way additive fit plus the ridge bridge applied to the raw reading. On unseen drugs (Sec. Ext. 6.6 and Sec. Ext. 6.7) a held-out drug has no fit rows, so its drug term is predicted from drug views (descriptions of a drug available before it is screened, such as its chemical structure, protein targets or reference expression signatures; App. Table S26): the drug effect $a_d$ by kernel ridge regression, or a drug-by-line effect by the Kronecker model below. In each fold the basis, the drug effects and the bridge are refit without the fold's drugs (the bridge's ridge and number of training steps chosen once on all fit rows of the inner split, the fold's held-out drugs included; Sec. Ext. 6.6), and the bridge is the neural bridge of Sec. Ext. 3.1 (App. V). The dynamics model of Sec. Ext. 6.7 is our model on the kernel-ridge skeleton; a further run also adds the unit's drug-free offset $o_u$ (App. P) to that skeleton. The SDE “trained on top of” the Kronecker model in Sec. Ext. 6.6 is the separable variant, defined next, on the Kronecker skeleton.

**The separable variant, the sealed-test candidate.** The *separable variant*, our pre-registered candidate for the sealed test (named in writing before the test rows, kept unread during development, were scored once; Sec. Ext. 5), splits the drift into a plate part and a plate-free drug part, $f = f_0(\zeta, t, \mathrm{ctx}_u) + f_1(\zeta, t, d, l)$: $f_0$ sees the unit's DMSO cells through $\mathrm{ctx}_u$ but not the drug, $f_1$ the drug and the line but not the unit, and with the drug switched off only $f_0$ acts. Assuming the DMSO-null loss is zero, the plate then reaches the drug effect only through $f_0$, which that loss constrains, and through $c_u$, which the bridge fixes (App. H.2). The separable networks we trained were narrower than registered, and the network scored on the sealed test was a shallower version of them (App. V).

**The Kronecker model.** The *proximal Kronecker model* (a name from the registered runs, like the linear and neural proximal bridges; these names denote plate-level bias estimators and a model built on them, not a separate proximal method; App. W.1) is kernel ridge regression of the plate-corrected shifts $S_r - V(\hat{\Gamma} - I)V^\top w_u$ on the (drug, line) grid: each pair is predicted, gene by gene, as $\hat{F} = K_{\cdot\Omega}(K_{\Omega\Omega} + \lambda I)^{-1}\bar{y}_\Omega$, with $\bar{y}_\Omega$ the mean plate-corrected shifts of the observed pairs $\Omega$, $K_{\Omega\Omega}$ the kernel among them, $K_{\cdot\Omega}$ the kernel between every pair and them, and $\lambda > 0$ a ridge penalty ($K$ here is a kernel, not the number of bridge components). The Kronecker kernel $K\big((d, l), (d', l')\big) = K_{\mathrm{drug}}(d, d')\, K_{\mathrm{line}}(l, l')$ treats $(d, l)$ and $(d', l')$ as similar only when both the drugs (by chemistry, protein targets and mechanism) and the lines are similar. It is the Gaussian-process limit of the transport model (App. H.3; kernel ridge regression returns the posterior mean of a Gaussian process, a prior under which any finite set of function values is jointly Gaussian with the kernel as covariance), assuming (a) the bridge has already removed the plate term; (b) the drift is linear in the cell state (an Ornstein–Uhlenbeck process): the same pull toward a centre for every drug and line, plus a constant force of the line and a constant force of the drug in that line; (c) the drug force has a Gaussian-process prior with covariance $K_{\mathrm{drug}} \otimes K_{\mathrm{line}}$; and (d) the measurement noise has the same covariance shape across genes as the signal. The Kronecker model's *drug part* (a baseline in Sec. Ext. 5) drops the component common to all drugs, the term that the constant part of $K_{\mathrm{drug}}$ adds identically to every drug's prediction.

### Ext. 5 Experimental Setup

This section defines how the results of Sec. Ext. 6 are scored: the data and the sealed splits, the plate-pair truth and its summaries, the plate-level test, the predictor metrics and the evidence tiers. It extends the main paper's Sec. 4 and the scores of its Sec. 5.4; where they differ, the main paper and App. A hold.

**Data and splits.** The development bench, the data on which every method was built and tuned, uses the Tahoe-100M plates whose drugs are dosed at 5 $\mu$M (micromolar, the drug concentration) [Zhang et al., 2025], with 2,000 genes. Its split is the response-blind group split of earlier work [Anonymous, 2026]: each (drug, line) group goes, with all its rows, to the training, validation or test set by a hash (a fixed pseudo-random assignment) fixed before any expression was read, so the split cannot depend on the measured responses (App. D). The 1,751 validation rows (302 drugs) were used in development and sealed on 2026-10-21 (set aside, so that no later choice of model or setting uses them; one registered look came after the seal); the 1,747 test rows were kept out of development and scored once. Both seals were self-imposed (how they were kept: Sec. Ext. 7); the look ledger (App. Table S76) lists every look at the sealed sets, with its date and registration, and the leaks we found. We therefore call the first set the *development-validation rows*: a ranking on them is a development result (Table S6). Only the sealed test rows can give a confirmatory result.

**Plate pairs: a truth that needs no correction model.** When the same drug at the same dose and the same line appear on two plates, the difference $D_i$ of pair $i$'s two wells is the plate difference plus noise, with no proxy involved, provided the drug acts alike on both plates; a drug-by-plate interaction, such as survival that depends on the plate, would leave drug effect in $D_i$. *Development*: 2,250 such pairs of training rows (56 drugs) on the development bench; every estimator is refit without the pair's drug (cross-fitting: the drugs are split into 5 folds, and the pairs of each fold are scored by estimators fitted on the other folds). *New plates*: 1,630 pairs (4 drugs, 50 lines) on the 8 Tahoe plates outside this bench, which carry the lower doses (0.05 $\mu$M and 0.5 $\mu$M), estimators frozen. Before any pair was read we registered the decisions F1–F4 (App. V): identify-then-denoise errs less than subtraction (F1) and than no correction (F2), and does not err more than the fitted scalar $\hat{\kappa}$ (F3) or the target-free scalar

$\hat{\rho}_{\mathrm{tr}}\hat{R}_{\mathrm{well}}$ (F4), a tie being allowed; both scalars are defined in Sec. Ext. 6.1. Adagrasib's rows on these plates had been used before, in the held-out-compound test (Sec. Ext. 6.1). *Score.* A correction predicts $\hat{D}_i$ from the two plates' wells other than the pair's own (their DMSO wells and, for some comparators, their other drug wells); its relative error on pair $i$ is $\mathrm{rel}_i = \|\hat{D}_i - D_i\|^2/\|D_i\|^2$, which is 1 for $\hat{D}_i = 0$ (no correction). The registered summary of a set of pairs is the mean of these ratios over clusters,

$$\overline{\mathrm{rel}} = \frac{1}{C}\sum_{c}\frac{1}{n_c}\sum_{i\in c}\mathrm{rel}_i, \qquad \mathrm{RoS} = \frac{\sum_i \|\hat{D}_i - D_i\|^2}{\sum_i \|D_i\|^2},$$

with $C$ clusters $c$ (drugs on the development pairs, lines on the new plates) and $n_c$ pairs in cluster $c$. $\overline{\mathrm{rel}}$ gives every pair's ratio the same weight within its cluster, whatever the size of its true difference, so a pair whose $\|D_i\|$ is near zero, where any nonzero correction has a large ratio, counts as much as a pair with a large plate difference. The ratio of summed errors $\mathrm{RoS}$, added post hoc on Tahoe and registered for L1000 (Sec. Ext. 6.4), weights pair $i$'s ratio by $\|D_i\|^2$: it is the share of the total plate difference that a correction leaves. For no correction both equal $1$. The summaries answer different questions: $\overline{\mathrm{rel}}$ asks how a correction does on a typical pair, $\mathrm{RoS}$ how much of the total plate difference it removes; Sec. Ext. 6.1 shows that the answers can differ in sign. *Effective sample and plate level.* Pairs that share a plate share its plate states, so the number of independent units is much smaller than the number of pairs. The development pairs come from only 5 plate pairs, and 74% of the pairs lie on plates 6 and 14 (Sec. Ext. 6.2). The new-plate pairs come from 28 plate pairs; 85% of the pairs are Adagrasib, and the pairs of the other drugs lie on 4 plate pairs. Intervals on the development pairs resample drugs, and on the new plates lines (the registered cluster level). Every plate-pair contrast is also read at the plate level, by the leave-one-plate-out jackknife that the revised protocol R2.0 makes its primary plate-level reading (pre-registration file, 2026-11-01; written after the new-plate results had been read, so on Tahoe these readings are post hoc; the L1000 addenda registered them). The jackknife is used because the plate, not the pair, is the unit that carries the shared plate state, so leaving out a whole plate removes every pair that depends on it. With $\hat{\theta}$ a contrast (the difference between the summaries of a pair of corrections, such as identify-then-denoise minus no correction), for each plate $k$ the contrast $\hat{\theta}_{(-k)}$ is recomputed on the pairs that do not touch $k$. With $N_{\mathrm{pl}}$ such plates and $\bar{\theta}$ the mean of the $\hat{\theta}_{(-k)}$, the jackknife variance is $\mathrm{se}_{\mathrm{jack}}^2 = \big((N_{\mathrm{pl}} - 1)/N_{\mathrm{pl}}\big)\sum_k(\hat{\theta}_{(-k)} - \bar{\theta})^2$. The statistic $t = \hat{\theta}/\mathrm{se}_{\mathrm{jack}}$ is referred to a $t$ distribution with $N_{\mathrm{pl}} - 1$ degrees of freedom for its $p$-value, and the minimum detectable effect is $\mathrm{MDE} = (t_{0.975} + t_{0.80})\,\mathrm{se}_{\mathrm{jack}}$ with $t_q$ the $q$-quantile of that $t$ distribution (the difference that a two-sided test at the 5% level detects with 80% power). We call a contrast *resolved at the plate level* when its 95% jackknife interval excludes $0$, and, when only its drug- or line-clustered interval excludes $0$, say that it holds by drug or by line only. When several registered decisions are tested together we also report Holm's step-down adjustment [Holm, 1979] of their $p$-values and the matching Holm-level intervals, which keeps the chance of any false call among them at the nominal level. A bootstrap over whole plate pairs, registered as a sensitivity of the new-plate test, ignores that different plate pairs share plates and weights every plate pair alike; we report it as registered, but it does not decide whether a contrast is resolved. *Size of the jackknife at few plates (post hoc).* With so few plates the $t$ approximation can be too liberal or too conservative, so we simulated it. For the plate-pair contrasts, a null simulation of each design (20,000 replicates per scenario; the observed between-plate-pair excess variance placed on plates, on plate pairs or nowhere, with Gaussian or sign-flipped noise; App. J.2) gives sizes (rates of false rejection at the nominal level of the 95% intervals) of 0.023–0.118 on the 6 development plates and 0.083–0.118 with heterogeneity between plates or plate pairs, the realistic case, so development $p$-values are optimistic. On the 8 new plates the sizes are 0.005–0.058, so new-plate $p$-values are not optimistic. Calibrated against the simulated null (for each contrast, the largest over the simulated scenarios of the share of null replicates with a $p$ at most the observed one), every new-plate contrast resolved at the plate level stays below the nominal level: identify-then-denoise minus none goes from $p = 0.0083$ to $0.0098$ under $\overline{\mathrm{rel}}$ and from 0.0009 to 0.0013 under RoS, and the median of the plate's other drug wells minus none from 0.041 to 0.044 under $\overline{\mathrm{rel}}$ (0.0010 under RoS). For the one-restriction reading of the transfer (Sec. Ext. 3.1), a row-level null with plate clusters puts the size near the nominal level (0.054–0.062 on the development and 0.044–0.064 on the new plates); its calibrated $p$ is 0.0092 on the development plates.

**Models and metrics.** Recall that a model predicts a shift $\hat{\Delta}_r$ of the unit's control, $\hat{Y}_r = W_u + \hat{\Delta}_r$ (Sec. Ext. 3). Baselines are the drug mean ($\hat{\Delta}_r$ is the mean of the shifts $S_{r'} = Y_{r'} - W_{u(r')}$ of (S4) over the drug's training rows $r'$, i.e. its training lines) and the two-way additive model ($\hat{\Delta}_r = a_d + \beta_l$, a drug effect plus a line effect fitted to the shifts by least squares: the skeleton $s_r$ of (S7) with $\hat{\Gamma} = I$). A per-drug ridge on line embeddings [Ahlmann-Eltze et al., 2025] adds $B_d^\top \phi_l$ to the two-way additive model, with $\phi_l$ the coordinates of line $l$'s DMSO profile on the leading principal components across lines and $B_d$ fitted per drug by ridge regression, i.e. least squares with a penalty that shrinks $B_d$ toward zero (App. Table S62). Our own reference models are the linear skeleton ($\hat{\Delta}_r = s_r$ of (S7), our model without the network $f$; “linear proximal bridge” in Table S6) and the Kronecker model and its drug part (Sec. Ext. 4). The published deep-learning predictors are CPA, scGen and State (Sec. Ext. 2; official code, trained from scratch on our training groups, no pretrained checkpoint used). Every model sees the plate: the linear and kernel baselines through $W_u$, CPA as a covariate (an extra input label), State as a batch label, scGen and ours through same-plate controls (they start from the unit's own DMSO cells). Models are scored on the development-validation rows above, new (drug, line) groups on the bench plates; App. C.8 lists further held-out sets. With $\mathrm{corr}_g$ the Pearson correlation across the $G$ genes and $\mathrm{mean}_g$ the mean over them, the *line-centred full-profile correlation* $r_{\mathrm{line}} = \mathrm{corr}_g(\hat{Y}_r - m_l,\, Y_r - m_l)$ and $\mathrm{MSE} = \mathrm{mean}_g(\hat{Y}_r - Y_r)^2$ score the whole prediction, plate included: by (S1), $Y_r - m_l = \tau_{dl} + \Gamma c_u + \varepsilon_r$, so a model is credited for predicting the plate term $\Gamma c_u$ as well as the drug effect $\tau_{dl}$. The subscript “line” names the centring (on the line mean $m_l$), not what is scored: a high $r_{\mathrm{line}}$ does not by itself show that a model predicts how a drug acts in a particular line. We therefore always report it next to $\mathrm{gap}_w$, defined next. Drug specificity is scored by $\mathrm{gap}_w$: how much better the predicted shift correlates with its own row's observed shift than with the shifts of other drugs on the same unit. The reference set $\mathcal{O}(r)$ holds up to 20 rows $j$ of the same unit and another drug ($u(j) = u$, $d(j) \neq d$), fixed per row and the same for every model,

$$
\begin{aligned}
\mathrm{gap}_w(r) = {} & \mathrm{corr}_g(\hat{Y}_r - W_u,\, Y_r - W_u) \\
& - \mathrm{mean}_{j \in \mathcal{O}(r)}\, \mathrm{corr}_g(\hat{Y}_r - W_u,\, Y_j - W_u),
\end{aligned}
$$

whose same-plate references cancel the plate (its dilution law, Prop. S2: a prediction that also gets right the part shared by all drugs of the unit has a smaller $\mathrm{gap}_w$; App. C.8). Intervals are 95% drug-bootstrap intervals (line-bootstrap on the new plates): the drugs are re-drawn with replacement 2,000 times, the mean score is recomputed on each draw, and the interval holds the middle 95% of these means. A difference between models is paired per drug (per line on the new plates): it is taken drug by drug before resampling, so what is hard for every model cancels. We call a difference higher or lower only when its interval excludes 0, and otherwise report no clear difference (we then also say that they tie; a tie is not a shown equivalence). These intervals assume (i) that drugs (lines on the new plates) are independent units and (ii) that the fitted models are fixed: they leave out the variation of retraining. A *pre-registered* hypothesis and its decision rule were written to a pre-registration file before the runs they govern; deviations are logged and first scores kept. Each result carries an evidence tier; from strongest to weakest, the tiers are:

- *confirmatory*: the sealed-test look;
- *pre-registered on fresh plates or a fresh compound*: frozen estimators on plates not used in development, or a compound held out of every fit;
- *pre-registered prospective*: predictions for new data fixed from target-free diagnostics of those data before any of their truths was built, by a rule formed after the Tahoe and first L1000 results (only the prospective L1000 test of Sec. Ext. 6.4);
- *pre-registered on development data*: registered, but on data already seen in development and possibly used there to select models;
- *pre-registered replication*: frozen before its data were read, but after the Tahoe results it tests were known, so its hypotheses were chosen knowing the Tahoe answer (only the second-screen replication of Sec. Ext. 6.4);
- *post hoc* (also called exploratory): found after seeing the data, a lead for a later test, written down before it ran but after the results that motivated it; *descriptive* marks a post hoc value reported without a test (App. C.8 and App. U).

### Ext. 6 Results

This section gives the results of the main paper's Sec. 5 at full length: whether a correction removes the plate difference on Tahoe (Secs. Ext. 6.1, Ext. 6.2 and Ext. 6.3; main Sec. 5.1), whether the findings hold on L1000 (Sec. Ext. 6.4; main Sec. 5.3) and how well the predictor does (Secs. Ext. 6.5–Ext. 6.7; main Sec. 5.4). The transfer and its leak (main Sec. 5.2) are in Sec. Ext. 3.1 and App. A.4. Where this text differs from the main paper or App. A, those hold. Paired differences, intervals, plate-level readings and evidence tiers are as defined in Sec. Ext. 5; every plate-pair result also gives its plate-level reading.

#### Ext. 6.1 Plate pairs on Tahoe: whether subtraction helps depends on the summary; identify-then-denoise beats no correction; the other-drug median has the lowest point error (post hoc)

**Plain subtraction is not reliably better than no correction.** Whether subtraction has a higher or a lower error than no correction depends on how the pairs are averaged, and neither direction is resolved at the plate level. Write $w_a, w_b$ for the line-centred DMSO readings of the pair's two units (Sec. Ext. 3.2). The corrections predict: no correction, $\hat{D} = 0$; raw DMSO subtraction, $\hat{D} = w_a - w_b$ (that is, $\Gamma = I$ and no shrinkage); identify only (a linear bridge), $\hat{D} = \hat{\Gamma}(w_a - w_b)$; a fitted scalar, $\hat{D} = \hat{\kappa}\,(w_a - w_b)$; identify-then-denoise, $\hat{D} = \hat{g}_a - \hat{g}_b$ with $\hat{g}$ from (S6). Under the registered summary $\overline{\mathrm{rel}}$, raw subtraction has a higher error than no correction (Fig. S2): 1.231 on the development pairs (subtraction minus none $+0.231$ $[+0.029, +0.456]$ by drug) and 1.217 on the new plates ($+0.217$ $[+0.127, +0.310]$ by line). On the new plates the estimators were frozen in the pre-registered evaluation, but this contrast was not among its registered decisions F1–F4 (Sec. Ext. 5). Post hoc readings qualify this result (all values: App. J and App. K). *Aggregation.* The excess comes from the pairs with the smallest true difference $\|D_i\|^2$, on which any nonzero correction has a large ratio: on the new plates the bottom quartile of $\|D_i\|^2$ carries 24% of the weight in the registered summary but 138% of the contrast (the other pairs pull it the other way). Under the ratio of summed errors, which weights each pair by the size of its true difference, subtraction minus none is $-0.221$ $[-0.286, -0.151]$ by line on the new plates, so there subtraction has the lower error. Prop. S1(iv) predicts the sign of this size-weighted summary: with a scalar transfer $\Gamma = \rho I$ (isotropy is not needed; the truth's well noise uncorrelated with the readings) subtraction has a lower expected squared error than no correction if and only if $\operatorname{tr}\Sigma_u / \operatorname{tr}\Sigma_c < 2\rho - 1$ (App. J). The ratio of summed errors estimates these expected errors; a mean of per-pair ratios, which weights pair $i$'s squared error by $1/\|D_i\|^2$, does not. *Drugs.* On the new plates the excess sits mainly in the MEK inhibitors Binimetinib and Trametinib, on which subtraction's mean relative error is 2.799 and 1.790 (exploratory; every drug: App. K). For these drugs the truth itself is in question (the drug-by-plate caveat of Sec. Ext. 5). *Plate level.* No reading of subtraction minus none is resolved at the plate level: $p = 0.494$ on the new plates ($p = 0.144$ for the ratio of summed errors) and $p = 0.823$ on the development plates. Whether subtraction beats no correction is therefore not settled: it is never resolved as better than no correction at the plate level, it is worse under the registered summary and for the MEK inhibitors, and the sign of its pair-level difference from no correction depends on how the pairs are weighted.

**The noise is well-to-well.** Under the registered summary an estimated transfer alone does not bring the error below no correction (under summed errors it does, post hoc; App. Table S37); the reading must also be shrunk, and the noise that matters lies between the unit's two DMSO wells rather than between its cells. The bridges of Fig. S2 (the skeleton's ridge bridge, the free 2SLS bridge and the neural bridge; they apply an estimated transfer to the raw reading without shrinking it) have a lower error than subtraction, but none is clearly below no correction: they correct the transfer, not the noise. One cross-fitted scalar on the raw DMSO difference, $\hat{\kappa} = \sum_i \langle w_{a_i} - w_{b_i},\, D_i \rangle / \sum_i \|w_{a_i} - w_{b_i}\|^2$ with the sums over the pairs $i$ of the other folds (the least-squares slope of the truth on the DMSO difference; a supervised calibration, since it uses targets), reaches a relative error of 0.836 [0.727, 0.955]. Prop. S1 predicts this scalar without targets, $\kappa \approx \kappa^* = \rho R$ (part (iv)), assuming (a) a scalar transfer, $\Gamma = \rho I$, and (b) a reliability $R = \operatorname{tr}\Sigma_c / \operatorname{tr}(\Sigma_c + \Sigma_u)$ measured with the right noise (no isotropy is needed; with isotropic covariances $R = \sigma_c^2/(\sigma_c^2 + \sigma_u^2)$). We take $\hat{\rho}_{\mathrm{tr}} = \operatorname{tr}\hat{\Gamma}/K$ from the free bridge (S5) and the pre-registered $\hat{R}$ from split cells: each unit's DMSO cells are split at random into halves, variation that the halves share counts as signal $\sigma_c^2$, and variation in

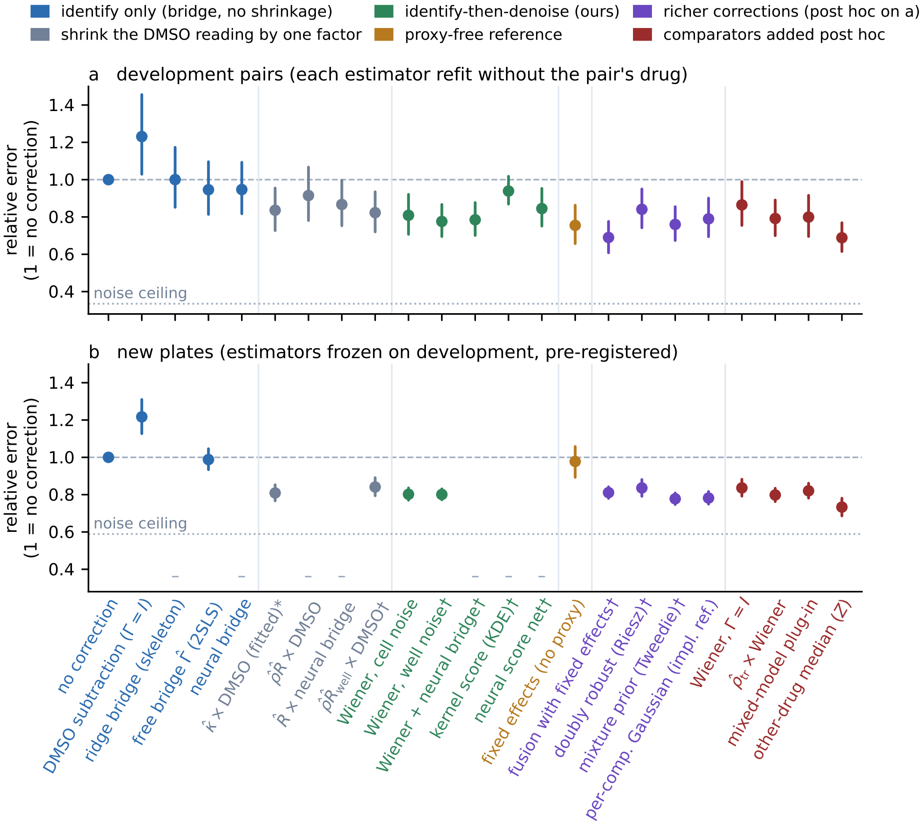


**Figure S2: Plate differences of one drug and line on two plates** (a proxy-free truth). $D = Y_a - Y_b$ is the observed difference of one drug and line on plates $a, b$ (bridge coordinates), $\hat{D}$ the difference a correction predicts from the two plates’ wells other than the pair’s own (DMSO wells or, for fixed effects and the other-drug median, other drug wells; Sec. Ext. 6.1); relative error $\|\hat{D} - D\|^2/\|D\|^2$, 1 for predicting no difference (dashed line), lower is better. Points: means; bars: 95% intervals; colours: families of corrections. *Wiener, well noise* is identify-then-denoise (post hoc on the development pairs, †; the pre-registered primary estimator on the new plates); *Wiener, cell noise* uses the cell-level noise pre-registered for the development pairs. (a) 2,250 development pairs from 5 plate pairs, each estimator refit without the pair’s drug; means of per-drug means (the registered summary), intervals resample the 56 drugs. (b) The same estimators frozen (noise re-estimated from the new DMSO wells, no target) on 1,630 pairs of 8 plates outside the development bench (28 plate pairs, 85% of the pairs Adagrasib), pre-registered; means of per-line means, intervals resample the 50 lines. Interval lengths in panels a and b are not comparable (different cluster levels). The rightmost family (*comparators added post hoc*, Table S2) is post hoc on both sets; “pre-registered” in panel b covers only the other columns. Richer corrections: post hoc on the development pairs (†), pre-registered on the new plates. A grey dash at the bottom marks a correction not run on those pairs. Dotted lines: noise ceilings, the error a perfect correction keeps because the truth is noisy; they count only the cell-sampling noise of the truth, not its well-to-well noise, so they are lower bounds (a 0.335 [0.302, 0.372], b 0.589 [0.552, 0.630]). Overlapping bars do not mean “no clear difference” (paired differences, cosines and values: App. Table S35). *Fitted to plate-pair targets of the other folds. †Development values post hoc (exploratory). *impl. ref.*: implementation reference of the pre-registered per-component denoisers, not a registered decision. Ledger imports are marked in App. Table S35 (App. X).

which they differ counts as noise $\sigma_u^2$. **The prediction was not supported**: $\hat{\rho}_{\mathrm{tr}}\hat{R} = 0.705$–$0.732$ lies above the fitted $\hat{\kappa} = 0.512$–$0.618$ in every fold. Post hoc, using each unit's two *wells* as the halves gives $\hat{R}_{\mathrm{well}} = 0.683$–$0.694$, well below the split-cell $\hat{R} = 0.878$–$0.883$, and the target-free scalar $\hat{D} = \hat{\rho}_{\mathrm{tr}}\hat{R}_{\mathrm{well}}(w_a - w_b)$ has a lower error than the fitted scalar ($-0.013$ [$-0.024$, $-0.005$]). Well-to-well variation is thus noise that a cell split counts as signal: each half of a random cell split holds cells of both wells, so whatever a well adds to all of its cells appears in both halves. The cell-level reading is **overturned**. The other DMSO reliabilities in this paper estimate the same share, also from the variation between a unit's DMSO wells, but on other rows, with other weights or with more wells ($\hat{R}_{\mathrm{well}}$ itself is fitted per cross-fitting fold on the development bench). On the new plates' DMSO wells it is 0.782. The reliability bound gives 0.794 [0.687, 0.902] on all development training rows, with each unit weighted by its drug rows (per plate, 0.574 on plate 13 and 0.815 on the others pooled; App. J.3). On L1000, where a plate has a median of 19 DMSO wells, it is 0.993 on A549 (the denoiser's trace ratio $\operatorname{tr}\hat{\Sigma}_c / \operatorname{tr}(\hat{\Sigma}_c + \hat{\Sigma}_u)$) and 0.990, 0.991 and 0.993 on the lines of the prospective test (split wells). No scalar reliability enters the Wiener filter: it shrinks with the matrix $\hat{\Sigma}_c(\hat{\Sigma}_c + \hat{\Sigma}_u)^{-1}$ of Eq. (S6), whose noise is the same well-level noise as that of $\hat{R}_{\mathrm{well}}$.

**Identify-then-denoise: pre-registered on new plates, it beats no correction.** Chosen post hoc on the development pairs and then frozen, identify-then-denoise met every registered decision F1–F4 on new plates under the registered summary and kept its gain over no correction at the plate level, but most of that evidence comes from one compound. The secondary registered predictions were not supported: a larger gain over subtraction than on the development pairs, and an error close to that of fixed effects, which it beat (App. V). The matrix Wiener filter (S6) shrinks the reading direction by direction by its reliability (here with the well-level noise just found) and then applies $\hat{\Gamma}$. On the development pairs it reaches 0.776 [0.695, 0.867] (intervals resample the 56 drugs; the pairs lie on 5 plate pairs). This is a post hoc result: we selected the filter among the estimators compared on these pairs, and it is not the lowest of them (fixed effects, which read the plate difference off the other drugs both plates carry, reach 0.755 [0.657, 0.863]; the fusion and per-component denoisers of Sec. Ext. 6.3, built on the Wiener filter, are lower; App. J.1). We therefore froze it and tested it on new plates. Before any expression value of a pair was read, we fixed the estimator, the registered decisions F1–F4 (App. V) and their predictions; only the noise covariances were re-estimated, from the new plates' DMSO wells. On a new plate a correction thus uses only that plate's DMSO wells and, for the instrument-based corrections, its non-target drug wells, never the target well: it is test-time adaptation without target leakage. All registered decisions F1–F4 came out as predicted (Fig. S2b; pre-registered on fresh plates); under the post hoc ratio of summed errors F3 and F4 would not (App. K). Identify-then-denoise reaches 0.801 [0.772, 0.831]. By line, as registered, its error is lower than that of no correction ($-0.199$ [$-0.228$, $-0.169$]), of DMSO subtraction ($-0.416$ [$-0.494$, $-0.339$]) and of the target-free scalar ($-0.040$ [$-0.070$, $-0.010$]). It ties the frozen supervised scalar $\hat{\kappa}$ ($-0.008$ [$-0.032$, $+0.016$]; the registered prediction allowed a tie), so on the new plates what it adds over $\hat{\kappa}$ is that it needs no target, not a lower error. Under the ratio of summed errors $\hat{\kappa}$ has the lower error (identify-then-denoise minus $\hat{\kappa}$ $+0.074$ [$+0.052$, $+0.098$] by line; plate-level $p = 0.036$, Holm-adjusted over F1–F4 0.108), so the tie holds under the registered summary only. The test assumes (a) that the transfer $\Gamma$ of (S1) is the same on the new plates, so that the development $\hat{\Gamma}$ applies there, and (b) that a reading's noise is the well-level noise of its own DMSO wells. Assumption (a) is not rejected at the plate level ($p = 0.116$; App. Table S41), but neither is $\Gamma = I$ ($p = 0.089$). *Plate level (post hoc).* The intervals above resample the 50 lines and treat $\hat{\Gamma}$, $\hat{\kappa}$ and the covariances as fixed, while the 1,630 pairs lie on only 28 plate pairs of 8 plates. With one plate left out at a time (Sec. Ext. 5), the gain over no correction is resolved: $-0.199$ [$-0.328$, $-0.070$] ($p = 0.0083$, MDE 0.178; calibrated against a null simulation of the new-plate design, $p = 0.0098$, Sec. Ext. 5). It stays resolved after Holm correction over F1–F4 (Holm-adjusted $p = 0.033$, 0.039 with calibrated $p$-values) and under the ratio of summed errors (plate-level $p = 0.0009$, calibrated 0.0013, Holm-adjusted 0.0034). The gain over subtraction holds by line only ($p = 0.149$, MDE 0.837). Under the ratio of summed errors it is smaller ($-0.084$ [$-0.139$, $-0.034$] by line; plate-level $p = 0.450$) and sits in the MEK inhibitors: per drug it is $-1.052$ for Binimetinib and $-0.580$ for Trametinib, but $-0.027$ for Adagrasib and $-0.008$ for Afatinib, whose intervals contain 0 (App. K). The gain over subtraction is thus large only on the drugs for which the truth itself is in question (Sec. Ext. 5). On the 6 development plates no contrast is resolved (identify-then-denoise minus none: $p = 0.644$, MDE 1.591). The registered plate-pair bootstrap and the secondary plate-level readings are in App. J. **Caveat:** Adagrasib at 0.05 $\mu$M supplies 1,392 of the pairs (85%) and was used before on these plates (in the held-out-compound test below; App. Table S76); the pairs of the other drugs lie on 4 plate pairs. Without Adagrasib (an analysis that was part of the registration) identify-then-denoise reaches 0.891 [0.835, 0.947], still lower than no correction ($-0.109$ $[-0.165, -0.053]$); for Binimetinib alone every correction has a higher error than no correction (App. V). Our conclusions on new plates are therefore limited to these few plate pairs and mostly to one compound.

**Held-out compound (pre-registered; fresh by compound, not by plate).** With Adagrasib held out of every fit on all plates (removed from the bridge components, $W$, $Z$ and every $\Gamma$ fit), identify only (the linear bridge, $\hat{\Gamma}$ applied to the DMSO reading's deviation) predicts each plate's deviation from the line's cross-plate mean better than DMSO subtraction (per-line squared-error reduction $+0.164$ $[+0.110, +0.229]$ in 40 training lines). We had registered little gain or a loss on most lines, so the prediction was not supported, in the bridge's favour (App. V).

**What the identification step adds beyond shrinkage (post hoc).** Almost all that $\hat{\Gamma}$ adds to a shrunk reading is one extra shrink factor, and a plate normalisation that uses no DMSO well has the lowest point error; under the registered summary no difference of this comparison is resolved at the plate level. Under the ratio of summed errors (post hoc) $\hat{\Gamma}$ adds no gain on the new plates: every correction of Table S2 has a lower error there than identify-then-denoise. To isolate the contribution of $\hat{\Gamma}$ we score, on the same pairs, folds and noise estimates, corrections that keep the shrinkage but replace $\hat{\Gamma}$ (Table S2): the Wiener filter with $\Gamma = I$; the same filter times the scalar $\hat{\rho}_{\mathrm{tr}}$ (a single shrink factor taken from $\hat{\Gamma}$); a target-free mixed-model plug-in, $\hat{D} = \hat{B}(w_a - w_b)$ with $\hat{B} = \widehat{\mathrm{Cov}}(Y_r, W_u)\widehat{\mathrm{Var}}(W_u)^{-1}$ the regression of drug-well readings on the DMSO reading; and $\hat{D} = Z_a - Z_b$, the difference of the two units' instruments $Z_{u,-d}$ (the median of the plate's other drug wells, the *other-drug median* below), a standard sample-based plate normalisation. At the headline clustering (drugs or lines): (i) Identify-then-denoise has a lower error than the Wiener filter with $\Gamma = I$, but it ties $\hat{\rho}_{\mathrm{tr}}\times$Wiener on both sets, so the matrix structure of $\hat{\Gamma}$ adds nothing we can detect. Under the ratio of summed errors the Wiener filter with $\Gamma = I$ has the lower error on the new plates (identify-then-denoise minus it $+0.049$ $[+0.033, +0.064]$ by line; plate-level $p = 0.162$) and no clear difference from identify-then-denoise on the development pairs ($-0.011$ $[-0.049, +0.022]$), so under that summary not even the extra shrink factor is a gain. (ii) The plug-in ties identify-then-denoise when frozen from the development folds (under the ratio of summed errors it has the lower error on the new plates); re-estimated on the new plates it has a lower error by line (identify-then-denoise minus it $+0.029$ $[+0.008, +0.049]$; plate-level $p = 0.550$, and 0.0091 under the ratio of summed errors), an asymmetric comparison, since the plug-in is refit there while identify-then-denoise stays frozen. (iii) The median of the plate's other drug wells has the lowest point error on both sets, and on the new plates it is also below every DMSO-based correction of Fig. S2b; it is the lowest of many columns compared post hoc, on plates that are no longer fresh data. Under the registered summary the plate-level jackknife gives $p \geq 0.311$ for every row, and its minimum detectable effect exceeds every registered-summary difference of the table. Under the ratio of summed errors the median's lead over identify-then-denoise on the new plates is resolved at the plate level ($+0.146$ $[+0.010, +0.281]$; $p = 0.038$, uncorrected for multiplicity; calibrated 0.044, App. Table S7; the simulated size of the new-plate jackknife is 0.005–0.058 over the contrasts simulated, Sec. Ext. 5), as is that of the re-estimated plug-in, both uncorrected for the many columns compared post hoc. *Where the extra factor comes from.* The factor $\hat{\rho}_{\mathrm{tr}}$ could come from the transfer ($\Gamma \approx \rho I$, or a non-scalar $\Gamma$) or from a reliability overstated by a DMSO-only term ($\phi_u$ of App. G, a term that the unit's DMSO wells share but its drug wells lack); the plate-clustered test of $\Gamma = I$ cannot separate the two. A post hoc bound on the development plates is inconclusive (App. J.3). With $\hat{\rho}_{\mathrm{tr}} = 0.822$, the normalised trace $\mathrm{tr}\,\hat{\Gamma}/K$ of the 2SLS bridge on all development training rows, a DMSO-only variance of $1/\hat{\rho}_{\mathrm{tr}} - 1 = 0.217$ of the plate variance would explain the whole factor with $\Gamma = I$. The bound estimates $\phi$, the DMSO-only variance as a share of the plate variance. Its scalar form, frozen as primary before the run, $\phi_{\mathrm{tr}} = \hat{\rho}_{\mathrm{tr}}/\rho_{\mathrm{DMSO}} - 1$ (with $\rho_{\mathrm{DMSO}}$ the transfer read from the drug wells' covariance with the DMSO reading, Sec. Ext. 3.1), lies close to this need ($+0.192$ $[-0.327, +0.712]$); its matrix form $\phi_{\mathrm{m}}$, built from the same moments as matrices, lies near zero ($+0.036$). After the first complete run we came to prefer the matrix forms, a deviation from the frozen rule that App. J.3 explains with the weight-matched comparison; every interval of every form contains 0. An edge position of the DMSO wells would act through either route (Sec. Ext. 3.1). The identification step is therefore useful as a test of how the plate reaches drug wells, not as a guide to the choice of correction (Sec. Ext. 6.4) or as a source of prediction gain on these plates.

**Why the plate's other drug wells do better, and what they estimate (post hoc reading).** The median of the plate's other drug wells needs no transfer and carries no reading noise, but it measures a drug's effect against the plate's median drug, and on the development plates that median drug is far from inert. By Eq. (S1), $Z_{u,-d} = \Gamma c_u + \nu_{u,-d}$ ($\Lambda = \Gamma$), with $\nu_{u,-d}$ the median of the other drugs' effects and noise. So $\hat{D} = Z_a - Z_b = \Gamma(c_a - c_b) + \nu_a - \nu_b$ is already on the drug-well scale and needs no estimate of $\Gamma$; and because it is a median over many drug wells rather than the mean of the unit's two DMSO wells, it carries no reading noise $e_u$ to shrink. Beyond the noise of the truth itself, its error is $\nu_a - \nu_b$. As a correction of a single row it changes the estimand: $(Y_r - m_l) - Z_{u,-d} = \tau_{dl} - \nu_{u,-d} + \varepsilon_r$ is the drug effect relative to the plate's median drug, $\tau - \nu$, not relative to DMSO. A plate-pair truth cannot detect this change of estimand, because it cancels whatever the two plates share, the drug effect included, and scores only the plate part of a correction. On the new plates the median's gain over no correction is resolved at the plate level ($-0.267$ [$-0.519$, $-0.014$]; $p = 0.041$, calibrated against a null simulation of the new-plate design 0.044, Sec. Ext. 5); its lead over identify-then-denoise is not under the registered summary, but is under the ratio of summed errors ($p = 0.038$, uncorrected for multiplicity; calibrated 0.044, App. Table S7; Table S2). The median is a valid correction when few drugs of a plate have an effect and the two plates' libraries are balanced: sample-based normalisation assumes a low hit rate per plate and degrades when it is high [Brideau et al., 2003, Malo et al., 2006, Mpindi et al., 2015], and our development libraries group drugs by mechanism class, with the stronger classes together (App. M). The same $\nu$ enters (M2), which requires that $\nu_{u,-d}$ be unrelated to the row's own drug effect. We measured its level and its plate-to-plate difference on the development plates (post hoc; App. L.2). *Level.* Over the lines, the median ratio of $\|\mathbb{E}_l \nu\|^2$, the squared norm of a line's mean $\nu$ (with $\mathbb{E}_l$ the mean over the line's units), to the squared norm of the line's mean drug shift from DMSO, $\|\operatorname{mean}_r(Y_r - W_u)\|^2$, is 0.666, at a median cosine of 0.863 between them. The plate's median drug thus carries about two thirds of the squared size of the line's mean drug shift, in nearly its direction, so the premise that few drugs have an effect fails on these plates. *Difference.* With $\Delta Z = Z_a - Z_b$, and assuming that $\nu_a - \nu_b$ is uncorrelated with the plate difference and with the truth's well noise, $\mathbb{E}\langle \Delta Z, D \rangle = \mathbb{E}\|\Gamma(c_a - c_b)\|^2$ is the squared size of the plate part of $\Delta Z$ and $\mathbb{E}\|\nu_a - \nu_b\|^2 = \mathbb{E}\|\Delta Z\|^2 - \mathbb{E}\langle \Delta Z, D \rangle$, an estimate that can be negative in a sample. Its ratio to that squared size is 0.035 on the replicate plates 6 and 14, which carry the same library so that $\nu$ cancels by design (one plate pair, no interval), and 0.454 [$-3.724$, 4.633] on the 583 pairs of the other plate pairs (plate jackknife). The largest values involve plate 9, so a property of plate 9 and a library difference are not separated (App. L.2). The median's development result therefore rests mainly on the replicate pair, which holds 74% of the development pairs. On the new plates (post hoc; App. L.2) the level is larger, 0.914 [0.872, 0.957] at a median cosine of 0.990, so their lower doses do not make the median drug inert; but the difference is a small part of the plate term (ratio 0.023 [$-0.164$, 0.211] on the 1,630 pairs, plate jackknife), although no new plate pair shares its (drug, dose) library. For a plate-pair score, which sees only this difference, that fits the median's lower point error there (0.733); it does not undo the change of estimand that the level implies.

#### Ext. 6.2 Replicate plates and well position

**Replicate plates: subtraction lowered the error on this pair, and identify-then-denoise did not beat it.** Plate 14 of Tahoe repeats plate 6, so the difference of a (drug, dose, line) group between the two plates is a truth in which the drug cancels and every well, drug or DMSO, keeps its position. Here subtraction lowers the error to 0.763 (Table S3). We pre-registered that identify-then-denoise would beat it, and **the prediction was not supported** ($+0.020$ [$-0.080$, $+0.122$]); under the post hoc ratio of summed errors subtraction has the lower error (identify-then-denoise minus subtraction $+0.151$ [$+0.033$, $+0.244$]). It shows no clear difference from ComBat either ($-0.005$ [$-0.060$, $+0.049$]; an empirical-Bayes batch correction [Johnson et al., 2007], here fitted in the bridge coordinates, whose prediction is the difference of the two plates' location shifts; Table S3), which has the lower error under the ratio of summed errors ($+0.067$ [$+0.011$, $+0.118$]), and our port of RUV-III is above no correction. Among the other registered comparators of this test, DMSO $z$-normalisation has the lowest point error on these plates (0.726 [0.588, 0.906]; minus subtraction $-0.036$ [$-0.049$, $-0.026$]), but it reads the original plate's treated row, which no other correction

**Table S2: What $\hat{\Gamma}$ adds beyond shrinkage** (post hoc; same pairs, folds, noise estimates and bootstrap as Fig. S2). Relative error (1 = no correction; registered summary, its interval below it) and the paired difference identify-then-denoise minus the row ($< 0$: identify-then-denoise better), 95% intervals clustered by drug (development) or line (new plates). Rows: *Wiener, $\Gamma = I$* is *denoise only* of the main text, the shrink $\hat{\Sigma}_c(\hat{\Sigma}_c + \hat{\Sigma}_u)^{-1} w_u$ with the well-level noise and no transfer; $\hat{\rho}_{\mathrm{tr}} \times$*Wiener* is the same shrink times $\hat{\rho}_{\mathrm{tr}} = \mathrm{tr}\,\hat{\Gamma}/K$ of the bridge that identify-then-denoise uses; the plug-in and the median are defined in Sec. Ext. 6.1. *Plate $p$ (MDE)*: leave-one-plate-out jackknife over the 6 development and 8 new plates, its $p$ and its minimum detectable effect; under the registered summary no difference is resolved at this level. On the development pairs the estimators are cross-fitted over drugs, not plates: $\hat{\Gamma}$ and the plug-in were fitted on other drugs' rows of the same plates whose states define the pairs. On the new plates every estimator is frozen from the development folds; the plug-in re-estimated on the new plates' rows of other drugs reaches 0.772 (identify-then-denoise minus it $+0.029$ $[+0.008, +0.049]$). *RoS (post hoc)*: the same difference under the ratio of summed errors $\mathrm{RoS}$ of Sec. Ext. 5, with its leave-one-plate-out $p$ in parentheses; under it, identify-then-denoise has the highest error of these corrections on the new plates. Intervals of the RoS column, its development values and the other rows (subtraction, $\hat{\kappa}$, $\hat{\rho}\hat{R}_{\mathrm{well}}$, identify only): App. Table S37. –: not applicable (identify-then-denoise minus itself). Other plate-level readings: App. J.

| | development pairs | | | new plates | | | |
| --- | --- | --- | --- | --- | --- | --- | --- |
| Correction | error | IDD − row | plate $p$ (MDE) | error | IDD − row | plate $p$ (MDE) | RoS: IDD − row (plate $p$) |
| identify-then-denoise (IDD) | 0.776 [0.695, 0.867] | – | – | 0.801 [0.772, 0.831] | – | – | – |
| Wiener, $\Gamma = I$ (denoise only) | 0.865 [0.755, 0.989] | −0.089 [−0.130, −0.050] | 0.589 (0.539) | 0.836 [0.792, 0.882] | −0.035 [−0.058, −0.014] | 0.615 (0.217) | +0.049 (0.162) |
| $\hat{\rho}_{\mathrm{tr}} \times$Wiener | 0.792 [0.700, 0.891] | −0.016 [−0.036, +0.002] | 0.852 (0.286) | 0.798 [0.763, 0.834] | +0.003 [−0.011, +0.016] | 0.931 (0.110) | +0.041 (0.062) |
| mixed-model plug-in | 0.800 [0.695, 0.916] | −0.024 [−0.060, +0.009] | 0.793 (0.299) | 0.821 [0.781, 0.861] | −0.019 [−0.039, +0.001] | 0.724 (0.171) | +0.052 (0.055) |
| other-drug median ($Z$) | 0.689 [0.615, 0.769] | +0.087 [+0.037, +0.139] | 0.676 (0.686) | 0.733 [0.686, 0.781] | +0.068 [+0.036, +0.101] | 0.311 (0.203) | +0.146 (0.038) |

uses. With two plates the leave-one-plate-out jackknife cannot be computed, so none of these readings has a plate-level counterpart.

**Different wells: the plate-level proxies are not enough.** For pairs at different wells, subtraction is far above no correction ($+0.820$ $[+0.341, +1.394]$), and identify-then-denoise shows no clear difference from no correction. A location-only ComBat fitted on all rows (post hoc, revision protocol R2.e) has a lower error than identify-then-denoise by drug cluster (identify-then-denoise minus it $+0.153$ $[+0.004, +0.312]$) but not at the plate level ($p = 0.660$; Tables S3 and S39). Under the post hoc ratio of summed errors subtraction shows no clear difference from no correction ($-0.094$ $[-0.348, +0.377]$), so this excess, too, depends on the weight that the registered summary gives to pairs with small true differences. A well-position proxy (a negative-control outcome from the same well on other plates, and its counterpart in the instrument) lowers the error ($-0.088$ $[-0.177, -0.006]$), but **not after Holm correction** over the three registered decisions (Holm-adjusted interval $[-0.194, +0.005]$; App. J.4). Read post hoc at the plate level, with Holm over the same decisions, the gain is resolved under the ratio of summed errors (Holm-adjusted $p = 0.0004$, not calibrated: on the development pair design the simulated size of this jackknife at the nominal level is 0.083–0.118 with heterogeneity, Sec. Ext. 5) but not under the registered summary (0.128). The gain sits in the different-dose pairs (pairs at different doses, whose truth assumes that the dose model removes the dose difference; $-0.125$ $[-0.220, -0.041]$; same dose $+0.006$ $[-0.090, +0.096]$). Under the ratio of summed errors the same-dose pairs also show a gain ($-0.054$ $[-0.137, -0.001]$), not resolved at the plate level ($p = 0.247$). Without plate 13 (descriptive), the order is position proxy, then identify-then-denoise, then subtraction (Table S3, last column); under the ratio of summed errors it is position proxy, subtraction, then identify-then-denoise (0.516, 0.545 and 0.614). On the replicate plates, where position cancels, the position proxy does not hurt; it even lowers the error slightly ($-0.024$ $[-0.041, -0.008]$; App. J.4).

**Reading (post hoc; a conjecture).** The evidence does not show that a shared well position is what makes subtraction work; the one known difference between the replicate-plate and the different-position readings is the DMSO layout and reliability of plate 13. A same-plate DMSO well measures the plate at its own position. On the development pairs of plates 6 and 14 (74% of them), subtraction scores 0.991 [0.827, 1.180], no clear difference from no correction. The replicate groups of these plates sit at the same well on both plates (1,706/1,706 replicate groups at the same position); that the development pairs share wells too is our inference. This is about where subtraction lies on the

**Table S3: Two later truths that need no proxy** (pre-registered on development data; written before the truths were read; relative error, lower is better, 1 = no correction; mean of drug-cluster means with 95% cluster-bootstrap intervals, which redraw whole drug clusters so that pairs sharing a drug are not counted as independent). *Replicate plates*: Tahoe plate 14 repeats plate 6, and each of the 1,706 (drug, dose, line) groups (*units* in the table) sits at the same well on both plates (checked); truth = plate 14 minus plate 6; noise ceiling (as in Fig. S2) 0.105, which counts only the cell-sampling noise of both drug rows and is therefore a lower bound on the error of a perfect correction. *Different positions*: cross-plate pairs of one drug and line at different wells, all 9,321 pairs, each truth dose-adjusted by a dose model fitted without the pair (App. Table S39 splits them into different-dose and same-dose pairs). All corrections act in the $K$ bridge coordinates. *Identify, then denoise (linear)*: the free 2SLS bridge with the matrix Wiener filter, not the neural bridge, and with the noise model of these tests rather than the well-level model of the main text (Eq. (S12)): $\hat{\Sigma}_u$ is a quarter of the line-pooled outer product of the difference between a unit's two DMSO well means, scaled by $2/J_u$ for $J_u$ usable wells, and $\hat{\Sigma}_c$ the positive part of the line-pooled covariance of the readings minus the mean $\hat{\Sigma}_u$; rows are weighted by $n/(n + n_0)$ and failed wells dropped (the precision weights of decision D2 of B1.10); every fit uses the other plates (replicate test) or the other base-name drug folds (different positions). *+ well-position proxy*: adds a position term to it; $W_{\text{pos}}$, the precision-weighted mean of training rows of other base drugs at the same well position and line in other plate-group folds (a negative-control outcome), and $Z_{\text{pos}}$, the same mean from the other half of those folds (its instrument), enter the 2SLS bridge beside $W_u$ and $Z$, and the position term is denoised like the plate term. *ComBat*: our port of parametric empirical-Bayes ComBat [Johnson et al., 2007], fitted on the other plates' rows with plate as batch and drug, dose and line protected; plates 6 and 14 enter as new batches whose location shift is estimated from their DMSO rows, and the prediction is the difference of their shifts, the same for every unit (the scale term does not enter). *RUV-III, latent port*: our port of RUV-III [Molania et al., 2019]; $V_k$ holds the top right singular vectors of the residuals of the replicate groups (drug, dose and line; DMSO rows grouped by line) on the other plates, every coordinate a negative control, $k = 1$ chosen among the candidate values by leave-one-plate-out error on those plates; the prediction is $V_k V_k^\top \Delta w$. [§]Registered comparators of the replicate test: *DMSO z-normalisation* predicts $(W_b - W_a) + (s_b/s_a - 1)(Y_a - W_a)$ for the original plate $a$ and its replicate $b$, with $s_u$ the per-coordinate standard deviation of the unit's DMSO cells; it assumes that $(Y - W_u)/s_u$ is plate-free and, unlike every other row, reads the original plate's treated row. *RUVs*: RUV-III with the DMSO rows of each line as the replicate set. Paired differences (registered summary): identify-then-denoise minus $z$-normalisation $+0.056$ $[-0.041, +0.156]$, minus RUVs $-0.260$ $[-0.378, -0.126]$; $z$-normalisation, the lowest point error on the replicate plates, minus subtraction $-0.036$ $[-0.049, -0.026]$. [¶]Post hoc (revision protocols RV.e on the replicate units and R2.e on the different-position pairs, run after the registered results were read): ComBat fitted on all fit rows with plate as batch and line as covariate, location shift only. Ratio of summed errors of every cell and plate-level readings of the different-position cells (post hoc; with two plates the replicate test has none): App. Table S39. [†]Descriptive subset: 6,395 of the 9,321 pairs involve plate 13, whose DMSO wells sit at wells 22/23 instead of 94/95; its intervals resample only 6 drug clusters. –: not run on these pairs; the registered ComBat, RUV-III, RUVs and $z$-normalisation belong to the replicate test (B1.1) only, and the registration of the different-position test (B1.10) has no counterpart of them. Sources: App. X.

| Correction | replicate plates (same well) | different positions (all pairs; doses adjusted) | different positions, without plate 13 (descriptive)[†] |
| --- | --- | --- | --- |
| No correction | 1.000 [1.000, 1.000] | 1.000 [1.000, 1.000] | 1.000 [1.000, 1.000] |
| DMSO subtraction | 0.763 [0.616, 0.950] | 1.820 [1.341, 2.394] | 0.990 [0.687, 1.356] |
| DMSO $z$-normalisation[§] | 0.726 [0.588, 0.906] | – | – |
| ComBat | 0.788 [0.697, 0.898] | – | – |
| ComBat, location only, all rows[¶] | 0.779 [0.690, 0.886] | 0.985 [0.881, 1.097] | 0.909 [0.757, 1.076] |
| RUV-III, latent port ($k = 1$) | 1.036 [1.017, 1.057] | – | – |
| RUVs, latent port ($k = 1$)[§] | 1.042 [1.020, 1.067] | – | – |
| Identify, then denoise (linear) | 0.783 [0.666, 0.926] | 1.138 [0.932, 1.369] | 0.732 [0.573, 0.897] |
| + well-position proxy | 0.758 [0.646, 0.897] | 1.050 [0.870, 1.258] | 0.619 [0.536, 0.703] |
| Units or pairs; drug clusters | 1,706; 44 | 9,321; 23 | 2,926; 6 |

different-position pairs once plate 13 is removed (Table S3, last column); on plates 3, 9, 12 and 13 it is above no correction (2.024 [1.490, 2.539]; App. V). Plate 13 carries most different-position pairs and the subtraction failure there. Its DMSO wells sit at wells 22/23 instead of 94/95, its DMSO reading is less reliable (0.574 against 0.815 on the other development plates; post hoc), and its per-plate transfer readings are near 1 (Sec. Ext. 3.1); dropping it leaves the estimated DMSO-only share about where it was (App. J.3), so plate 13 is not the source of a DMSO-only term (Sec. Ext. 6.1). We have not checked the wells of the development pairs, so the position reading stays a conjecture, and the layout advice of Sec. Ext. 7 is a precaution, not a tested rule; the fuller causal graph of App. N has a node for the well position. *The same plates, different readings.* On plates 6 and 14 subtraction scores 0.763 in the replicate test (Table S3) but its development-pair value above. Subtraction fits nothing, so the gap comes from what the analyses score: their rows, basis, weights and truth noise differ (App. K). We have not isolated which of these explains the gap.

##### Ext. 6.3 Richer DMSO-based corrections: small gains at most

Among the DMSO-based corrections, only *per-component denoisers* (each bridge component of the reading denoised separately, with a learned one-dimensional prior or score) improved on the plain Wiener filter, and only slightly (catalogue with intervals: App. J.5). On the new plates, where a tie had been registered, they did so (paired differences $-0.023$ to $-0.019$; 4 of 4 intervals below 0), so the registered prediction was not supported, in their favour. That gain is carried by the Adagrasib pairs (without them $+0.017$ to $+0.024$). On the development pairs only the nonlinear ones did ($-0.017$ to $-0.012$; a non-Gaussian prior makes the denoised value a nonlinear function of the reading). A per-component Gaussian with nothing learned gives the whole gain on the new plates ($-0.019$ $[-0.031, -0.008]$: regularisation rather than nonlinearity) but not on the development pairs ($+0.014$ $[-0.007, +0.038]$), so this reading is post hoc and open. *A neural bridge and full-dimensional kernel and network denoisers* did not improve on it (development pairs): the denoised plate states are close to Gaussian, under which the Bayes denoiser (the posterior mean of $c_u$ given the reading) is linear, the Wiener filter itself, provided the noise is Gaussian too; and with 300 units we expect a network to memorise them (a synthetic check agreed, but its output was not kept, so this is not a reported result; App. V). *Fusion with fixed effects* averages the Wiener estimate $\hat{D}_1$ and the fixed-effects estimate $\hat{D}_2$ (the plate difference read off the other drugs both plates carry) with precision weights, $(V_1^{-1} + V_2^{-1})^{-1}(V_1^{-1}\hat{D}_1 + V_2^{-1}\hat{D}_2)$, where $V_1, V_2$ are their error covariances. It showed no clear difference from the Wiener filter on the new plates ($+0.010$ $[-0.005, +0.024]$), so the registered prediction of a gain (G1) was not supported (App. V). Its $V_1$ and $V_2$, estimated without a target, understate the real errors, so the weights over-trust the less calibrated estimate. *A doubly robust (Riesz) correction* adds to the Wiener estimate a residual from the drugs both plates carry, weighted by a function $q(Z)$ of the instrument (the Riesz representer); such estimators stay consistent if either the outcome bridge or the weights are right. It raised the error on the new plates under the registered summary ($+0.034$ $[+0.008, +0.061]$) and lowered it slightly under the post hoc ratio of summed errors ($-0.017$ $[-0.031, -0.004]$); neither is resolved at the plate level (App. K). *The denoiser inside our model's skeleton* (the identify-then-denoise correction in place of the raw plate correction in $s_r$ of (S7); this also swaps the ridge bridge for the free one, so the effect of the denoiser and that of the bridge are confounded) lowered the full model's $r_{\text{line}}$ slightly ($-0.0007$ $[-0.0013, -0.0002]$, where higher is better; inner split, exploratory; the inner split scores training rows held out from fitting, App. R). App. Fig. S7 gives the common reason: every DMSO-based correction predicts $\hat{D}$ along nearly the same direction $v$, and along a fixed $v$ even the best length leaves a relative error of $1 - \cos^2(v, D)$ (App. Prop. S6); so what can still improve is length, not direction. A correction that does not start from the DMSO reading, such as the median of the plate's other drug wells (Table S2), is not bound by this ceiling.

##### Ext. 6.4 Replication on a second screen and a prospective test

**Design.** After the Tahoe results were known, we registered a replication of the plate-pair audit on a second screen and froze its addendum before any of its expression values was read: a pre-registered replication (Sec. Ext. 5; App. O). The screen is the L1000 assay of LINCS (the Library of Integrated Network-based Cellular Signatures) [Subramanian et al., 2017], which measures a panel of landmark genes in bulk wells (one profile per well, not per cell), restricted to the line we had on disk, A549; with a single line, a unit is a plate. The primary time point is 24 h, with 111,843 pairs (one compound at one dose on two plates) from 4,017 compound-dose groups, on 7,818 plate pairs of the 158 plates; 6 h is a registered secondary. The estimators are the Tahoe code with the Tahoe settings (instrument $Z_{u,-d}$, noise measured between the plate's DMSO wells, cross-fitting over compound folds), except that the basis of the bridge, $K = 20$ principal components, is fitted on the DMSO wells only (on Tahoe, on all training rows), which keeps treated responses out of it. *What “no correction” means on L1000.* The profiles we use (level 3) have already been invariant-set scaled per well and then quantile-normalised across all wells of each plate, treated wells included [Subramanian et al., 2017]. No correction is therefore the profile after a per-plate quantile normalisation, which already removes much of the plate-level shift of the expression distribution, can bring the transfer toward full and can

**Table S4: The plate-pair claims on a second screen** (L1000 A549; pre-registered replication, frozen before its data were read, after the Tahoe results were known; App. O). *Registered verdicts*: at 24 h 4 of the 9 claims replicate, 5 have the Tahoe sign but are unresolved and 0 fail; at 6 h 8 replicate and 1 fails. Contrasts ($< 0$: the first correction is better) read by the leave-one-plate-out jackknife over 158 plates at 24 h (estimate, 95% interval, $p$) and 66 plates at 6 h (verdict only); the jackknife treats plates as independent, although L1000 plates are processed in batches; read post hoc with the 64 compound-plate batches as clusters, no verdict changes, but with bead batches as clusters only 5 of the 8 replicating 6 h claims remain (24 h unchanged; App. O). The smallest $p$-values are printed as a bound. $\overline{\mathrm{rel}}$: registered summary, the mean of per-pair ratios; RoS: ratio of summed errors; IDD: identify-then-denoise. Verdicts: *replicates* = Tahoe sign and plate-level interval excluding 0; *same sign, unresolved* = Tahoe sign only (the rule's “consistent”); *fails* = opposite sign. Last row: plate-clustered test of $\Gamma = I$ with the scalar transfer $\hat{\rho}_{\mathrm{2SLS}}$ and its 95% set (*replicates*: $\hat{\rho}_{\mathrm{2SLS}} < 1$ and $\Gamma = I$ rejected; *same sign, unresolved*: $\hat{\rho}_{\mathrm{2SLS}} < 1$ only).

| | Tahoe sign | | 24 h, $\overline{\mathrm{rel}}$ | | 24 h, RoS | | 6 h verdict | |
|---|---|---|---|---|---|---|---|---|
| Contrast | $\overline{\mathrm{rel}}$ | RoS | $\hat{\theta}$ ($p$) | verdict | $\hat{\theta}$ ($p$) | verdict | $\overline{\mathrm{rel}}$ | RoS |
| IDD − none | $-$ | $-$ | $-0.130$ $[-0.488, +0.228]$ $(0.475)$ | same sign, unresolved | $-0.830$ $[-0.878, -0.782]$ $(< 10^{-6})$ | replicates | replicates | replicates |
| IDD − subtraction | $-$ | $-$ | $-0.923$ $[-3.089, +1.243]$ $(0.401)$ | same sign, unresolved | $-0.032$ $[-0.096, +0.032]$ $(0.322)$ | same sign, unresolved | replicates | replicates |
| subtraction − none | $+$ | $-$ | $+0.793$ $[-1.668, +3.255]$ $(0.525)$ | same sign, unresolved | $-0.798$ $[-0.892, -0.705]$ $(< 10^{-6})$ | replicates | fails | replicates |
| other-drug median ($Z$) − none | $-$ | $-$ | $-0.450$ $[-0.547, -0.353]$ $(< 10^{-6})$ | replicates | $-0.852$ $[-0.893, -0.812]$ $(< 10^{-6})$ | replicates | replicates | replicates |
| $\Gamma = I$, plate-clustered | not rejected | | $\hat{\rho}_{\mathrm{2SLS}} = 0.984$, set $[0.920, 1.090]$, $p = 0.575$: same sign, unresolved | | | | rule met; no scalar transfer fits (set empty; $\hat{\rho}_{\mathrm{2SLS}} = 0.982$, $p = 0.009$) | |

favour subtraction; the replication tests the corrections on the plate difference that this normalisation leaves. The level-4 signatures of the Connectivity Map (CMap) itself are robust $z$-scores of each well against a plate reference, either the population of the plate's wells or its vehicle-control wells [Subramanian et al., 2017]; our comparison of the median of the other drug wells with DMSO subtraction contrasts the same kinds of reference.

**Registered verdicts.** The rule compares the sign of each contrast with Tahoe's and counts a claim as replicated only when the plate-level interval also excludes $0$. At 24 h, 4 of the 9 registered claims replicate, 5 have the Tahoe sign but are unresolved, and 0 fail (Table S4). The 4 that replicate are the median of the other drug wells minus none (under both summaries), and identify-then-denoise minus none and subtraction minus none under the ratio of summed errors. The 5 that keep the Tahoe sign but are unresolved are the contrasts under the registered summary (identify-then-denoise minus none, identify-then-denoise minus subtraction, subtraction minus none), identify-then-denoise minus subtraction under the ratio of summed errors, and $\hat{\rho}_{\mathrm{2SLS}} < 1$ ($\Gamma = I$ not rejected). At 6 h 8 claims replicate and 1 fails: subtraction minus none under the registered summary, where subtraction beats no correction ($-0.324$ $[-0.539, -0.109]$). The $\Gamma = I$ claim at 6 h meets the rule's wording ($\Gamma = I$ rejected, $\hat{\rho}_{\mathrm{2SLS}} < 1$), but its confidence set is empty, so no scalar transfer fits, as on the exploratory union of the Tahoe plates (Sec. Ext. 3.1); this is not a transfer below full. The plate jackknife treats the plates as independent, but L1000 plates share processing batches. Read post hoc with the 64 compound-plate batches of the 24 h slice as clusters (leave one batch out), no verdict changes at either time point, and the test of $\Gamma = I$ gives $p = 0.599$ (set $[0.905, 1.110]$). With bead batches as clusters instead (the batch of detection beads recorded for each plate), the 24 h verdicts again do not change, but at 6 h only 5 of the 8 replicating claims remain: identify-then-denoise minus subtraction under both summaries and the test of $\Gamma = I$ keep the registered direction but are unresolved (App. O). The prospective test below clusters by compound-plate batch; no bead-batch reading of it is stored. Holm's adjustment over the 9 registered claims of a time point (post hoc; the addendum applies none) changes no verdict either: 4 claims still replicate at 24 h and 8 at 6 h. In one family over both time points 9 of the 12 replicating claims remain; the 6 h test of $\Gamma = I$ (Holm-adjusted $p = 0.142$) and identify-then-denoise minus subtraction at 6 h under both summaries keep the registered direction but are then unresolved.

**Reading (post hoc).** *Corrections against none.* At 24 h the median of the other drug wells beats no correction at the plate level under both summaries, and identify-then-denoise does so under the ratio of summed errors ($-0.830$ $[-0.878, -0.782]$). Under the registered summary its difference is unresolved. That summary is dominated by the many compound-dose groups seen only on replicate plates of one batch, whose true differences are small: $0.435$ of these same-batch pairs have $\|D\|^2$

below the noise of the truth, so their noise ceiling exceeds 1 under the registered summary but is 0.481 under the ratio of summed errors (App. O). *Subtraction.* Only in the primary 24 h slice does the sign of subtraction minus none flip with the summary, as on Tahoe. Under the ratio of summed errors it lies below no correction, resolved at the plate level ($-0.798$ $[-0.892, -0.705]$), and removes most of the plate difference; on the Tahoe new plates it is $-0.221$ $[-0.539, +0.097]$ at the plate level, unresolved ($p = 0.144$; $-0.221$ $[-0.286, -0.151]$ by line). Under the registered summary it lies above no correction, but this estimate is unresolved ($+0.793$ $[-1.668, +3.255]$, MDE 3.513) and dominated by noise: it comes from the same-batch pairs (relative error of subtraction 2.122 there, 0.359 on cross-batch pairs). On cross-batch pairs (subtraction minus none under the registered summary $-0.651$ $[-0.913, -0.389]$ at different wells and $-0.288$ $[-0.480, -0.096]$ at the same well; App. O) and at 6 h ($-0.324$ $[-0.539, -0.109]$) subtraction beats no correction under both summaries. Pairs at the same well gain no more than pairs at different wells, so L1000 shows no same-well advantage. Prop. S1(iv) favours subtraction on L1000, trivially: with $\Gamma = \rho I$ subtraction beats no correction when $\operatorname{tr}\Sigma_u / \operatorname{tr}\Sigma_c = 1/R - 1 < 2\rho - 1$, and the sides are 0.007 and 0.968 (from the reliability $R$ and $\hat{\rho}_{\mathrm{2SLS}}$; a scalar plug-in, not a registered quantity). On Tahoe, with $\hat{R}_{\mathrm{well}} = 0.683$–$0.694$ and $\hat{\rho}$ between 0.719 ($\hat{\rho}_{\mathrm{2SLS}}$, one restriction) and 0.822 ($\hat{\rho}_{\mathrm{tr}}$), the sides of the condition overlap on the development plates, so Prop. S1(iv) does not decide the sign there; on the new plates ($\hat{R}_{\mathrm{well}} = 0.782$) it holds over this range of $\hat{\rho}$, as does the observed sign under the ratio of summed errors ($-0.221$ $[-0.286, -0.151]$ by line); it says nothing about the registered summary. *Transfer.* At the primary time point the registered test of $\Gamma = I$ is not rejected on either screen (Tahoe $p = 0.146$ on the development and 0.089 on the new plates; L1000 at 24 h $p = 0.575$). At 6 h on L1000 it is rejected ($p = 0.009$) with an empty scalar set, as on the exploratory union of the Tahoe plates (Sec. Ext. 3.1). At the primary time point the screens differ only in a post hoc reading. The one-restriction reading $\hat{\rho}_{\mathrm{2SLS}}$ puts the scalar transfer below full on the Tahoe development plates (0.719 [0.568, 0.870], a jackknife over 6 plates, $p = 0.0049$, calibrated 0.0092; Sec. Ext. 5), and a similar point estimate recurs on the new plates (0.727 [0.501, 0.953], calibrated $p$ 0.034, 0.103 after Holm over the one-restriction readings computed there, of which the trace moment and $\hat{\rho}_{\mathrm{tr}}$ are unresolved; Sec. Ext. 3.1). On L1000 the same reading is $\hat{\rho}_{\mathrm{2SLS}} = 0.984$ $[0.959, 1.009]$ over 64 batches (0.984 [0.962, 1.006] over the 158 plates); both L1000 intervals contain 1. On Tahoe the development interval does not, and the new-plate interval excludes 1 only before Holm's adjustment over the one-restriction readings computed there (Holm-adjusted calibrated $p = 0.103$). *Shrinkage.* With a median of 19 DMSO wells per plate the reliability of the reading is about 0.993 (Tahoe: 0.683–0.694 with two wells per unit), so the Wiener filter barely changes it; under the ratio of summed errors identify-then-denoise stays close to subtraction ($-0.032$ $[-0.096, +0.032]$), and no gain of $\hat{\Gamma}$ over the Wiener filter with $\Gamma = I$ is resolved ($p = 0.357$ under the ratio of summed errors). The median of the other drug wells also errs less than identify-then-denoise at the plate level ($+0.022$ $[+0.008, +0.037]$ under the ratio of summed errors, uncorrected for multiplicity). Its reference is the plate's median drug, which on L1000 carries a large share of the mean drug shift ($\|\mathbb{E}\nu\|^2$ over the squared mean shift 0.816 [0.375, 1.257], cosine 0.961 [0.914, 1.007], by batch; the cosine's jackknife interval is not clipped, so its upper end can pass 1), so the median changes the estimand there too, although its plate-to-plate difference is a small share of the plate term on the pairs (0.015 [0.002, 0.028]). These readings led to the prospective test below.

**Qualifiers of the L1000 results (stated once; the other sections point here).** The replication covers a single line of one assay and was registered after the Tahoe results. Its input is normalised per plate, with the consequences stated in *Design* above. Its plates are nested in processing batches. Nothing that varies across lines on a plate is tested. The 24 h slice holds only part of each plate's drug wells, so its instrument is the median over these wells. It does not test the predictor, the replicate-plate and position results or the sealed test (App. O). The prospective test below shares the assay and the input level.

**Prospective test on 3 further L1000 lines (pre-registered prospective).** We then asked whether target-free diagnostics can choose the correction in advance. We chose 3 further L1000 lines from metadata only, the lines with the most plates (A549 excluded): PC3 at 24 h, U2OS at 6 h and MCF7 at 24 h. On each line we computed the diagnostics from DMSO wells and drug rows, without forming any plate pair: the reliability of the DMSO reading, the plate-clustered test of $\Gamma = I$ and $\hat{\rho}_{\mathrm{2SLS}}$. An addendum then froze a regime for each line and a prediction for each contrast, before any plate-pair truth was built (App. O). The rule sorts each line into a regime. Subtraction suffices (regime S) where

**Table S5: Prospective test on further L1000 lines** (pre-registered prospective; App. O). The lines were chosen from metadata only; their diagnostics, regimes and predictions were frozen before any plate-pair truth was built. $R$: reliability of the DMSO reading (split DMSO wells). $\Gamma = I$: plate-clustered test, its $p$ (at the resampling floor printed as a bound) and the 95% confidence set of a scalar $\Gamma = \rho I$ (empty: no scalar transfer is accepted). $\hat{\rho}_{2\mathrm{SLS}}$: the scalar transfer with its 95% leave-one-compound-plate-batch-out interval, the reading by which the rule's extension puts a line in regime I. Regime of the registered rule: S, subtraction suffices; I, identification needed; U, undetermined. Contrasts ($< 0$: the first correction is better): ratio of summed errors, read leave one compound-plate batch out, estimate and 95% interval. Every contrast against none was predicted below 0 and is a hit. Identify-then-denoise (IDD) minus subtraction was predicted by the regime: S, no difference (an interval containing 0, no equivalence margin); I, IDD better, resolved; U, IDD not resolved as worse. *plug-in*: the value of IDD minus subtraction that the scalar plug-in of Prop. S1 predicted from the frozen diagnostics (a secondary reading of the addendum, Sec. Ext. 6.4); it uses the reliability implied by $\hat{\Sigma}_c, \hat{\Sigma}_u$ (0.993, 0.991, 0.993), not the split-well $R$.

| | | | | | | against none (all hits) | | | IDD − subtraction | | |
|---|---|---|---|---|---|---|---|---|---|---|---|
| Line | h | $R$ | $\Gamma = I$ | $\hat{\rho}_{2\mathrm{SLS}}$ | regime | IDD | subtraction | other-drug median ($Z$) | predicted | observed | outcome |
| PC3 | 24 | 0.990 | not rejected ($p = 0.088$), set [0.980, 1.005] | 0.988 [0.977, 0.999] | S | $-0.839\ [-0.870, -0.809]$ | $-0.834\ [-0.865, -0.803]$ | $-0.851\ [-0.877, -0.825]$ | no difference<br>plug-in $-0.00032$ | $-0.0052\ [-0.0079, -0.0025]$ | miss |
| U2OS | 6 | 0.991 | rejected ($p \leq 0.0001$), set empty | 0.989 [0.984, 0.994] | I | $-0.840\ [-0.859, -0.820]$ | $-0.841\ [-0.860, -0.822]$ | $-0.839\ [-0.860, -0.819]$ | IDD better<br>plug-in $-0.00037$ | $+0.0013\ [-0.0002, +0.0029]$ | miss |
| MCF7 | 24 | 0.993 | rejected ($p = 0.0003$), set empty | 0.988 [0.973, 1.004] | U | $-0.867\ [-0.893, -0.841]$ | $-0.863\ [-0.890, -0.836]$ | $-0.879\ [-0.901, -0.856]$ | IDD not resolved worse<br>plug-in $-0.00034$ | $-0.0038\ [-0.0064, -0.0011]$ | hit |

$\Gamma = I$ is not rejected and the reading is reliable. Identification is needed (regime I) where the reading is unreliable, or where $\Gamma = I$ is rejected and $\hat{\rho}_{2\mathrm{SLS}}$ is resolved below 1, by its scalar set or by its leave-one-batch-out interval (an extension fixed before the diagnostics were run). Otherwise the regime is undetermined (U). The extension alone puts U2OS in regime I; without it U2OS would be in regime U and its claim against subtraction a hit. On MCF7 the leave-one-batch-out interval contains 1 (App. O). It predicts that identify-then-denoise and the other-drug median each beat no correction on every line, and, from the sign condition of Prop. S1(iv) evaluated on the frozen diagnostics ($1/R - 1 < 2\hat{\rho}_{2\mathrm{SLS}} - 1$), that subtraction does too. These claims against no correction were the low-risk part of the test: the addendum had retrodicted them on A549 before it was frozen. Against subtraction it predicts no difference in regime S, a resolved gain of identify-then-denoise in regime I, and no resolved loss in regime U. The primary reading is the ratio of summed errors, with batches as clusters. *Hits.* 10 of the 12 registered claims hold (Table S5). Identify-then-denoise, subtraction and the other-drug median each beat no correction on every line, resolved at the batch level, and each removes most of the plate-pair error (identify-then-denoise minus none $-0.839\ [-0.870, -0.809]$ on PC3, $-0.840\ [-0.859, -0.820]$ on U2OS and $-0.867\ [-0.893, -0.841]$ on MCF7); these gains also hold under the registered summary. The sign condition of Prop. S1(iv) thus held on every line, an easy prediction at these reliabilities. *Misses.* Both misses are predictions of identify-then-denoise against subtraction, the claims the rule exists for. On PC3 (regime S) the predicted tie is a resolved but negligible gain ($-0.0052\ [-0.0079, -0.0025]$). On U2OS (regime I) the predicted gain is absent ($+0.0013\ [-0.0002, +0.0029]$). The claim holds only on MCF7 (regime U), whose prediction is the weakest; by the registered line-level criterion (every claim of a line holds), the rule predicted MCF7 alone correctly. The rule is therefore not supported prospectively, and we withdraw the hypothesis that the test of $\Gamma = I$ and the reliability tell which correction a screen needs. *What the scalar plug-in predicted* (a secondary reading of the addendum, added after the diagnostics were read and before any truth was built). The scalar plug-in, not the mixed-model plug-in of Sec. Ext. 6.1, is the formula of Prop. S1 with $\Gamma = \rho I$, evaluated on the frozen diagnostics. It put the gain of identify-then-denoise over subtraction near zero on every line, an easy prediction at a reliability and a transfer near 1, and the addendum flagged that this conflicts with the rule on U2OS. Write $\Delta w = w_a - w_b$; the plate-pair truth is $D$. For every scalar $\kappa$, $\mathbb{E}\|D - \kappa\Delta w\|^2 = \mathbb{E}\|D - \kappa^*\Delta w\|^2 + (\kappa - \kappa^*)^2\,\mathbb{E}\|\Delta w\|^2$ with $\kappa^* = \mathbb{E}\langle D, \Delta w\rangle/\mathbb{E}\|\Delta w\|^2$, because the residual of the best scalar is orthogonal to $\Delta w$ (App. I); under the assumptions of Prop. S1 with $\Gamma = \rho I$, $\kappa^* = \rho R$ with $R = \operatorname{tr}\Sigma_c/\operatorname{tr}(\Sigma_c + \Sigma_u)$, whatever the shape of $\Sigma_c$ and $\Sigma_u$. Subtraction ($\kappa = 1$) thus errs by $(1 - \rho R)^2\,\mathbb{E}\|\Delta w\|^2$ more than the best scalar, the plug-in's gain. The matrix filter of identify-then-denoise can gain more, but no predictor linear in the readings can gain more over subtraction than $2\operatorname{tr}[(\Gamma - I)\Sigma_c(\Gamma - I)^\top] + 2\operatorname{tr}\Sigma_u$, the part of subtraction's error that is not drug-well noise, which is $\left[(1 - \rho)^2 R + (1 - R)\right]\mathbb{E}\|\Delta w\|^2$ for $\Gamma = \rho I$; the bound covers every predictor from the readings, linear or not, if the drug-well noise $\xi$ is mean-independent of them, $\mathbb{E}[\xi \mid w_a, w_b] = 0$ (App. I). Both are put on the scale of

Table S5, a ratio of summed errors, by dividing by a target-free $\mathbb{E}\|D\|^2 \approx 2(\hat{\rho}^2_{2SLS} \operatorname{tr} \hat{\Sigma}_c + \operatorname{tr} \hat{T}_l)$, which takes the noise of one drug well to equal the between-well noise $\hat{T}_l$ of the line's DMSO wells (step (b) of Sec. Ext. 3.2); the addendum fixed this scale before any truth. With the reliabilities implied by $\hat{\Sigma}_c, \hat{\Sigma}_u$ (0.993, 0.991 and 0.993) and $\hat{\rho}_{2SLS}$ of 0.988, 0.989 and 0.988, the plug-in puts identify-then-denoise minus subtraction at $-0.0004$ to $-0.0003$, and the bound (a formula added after the truths, evaluated on the frozen diagnostics alone) puts any gain over subtraction below 0.0064 to 0.0085: identify-then-denoise has little to add. On U2OS and MCF7 the scalar family is itself rejected (empty scalar sets), so there $\hat{\rho}_{2SLS}R$ only approximates $\kappa^* = \operatorname{tr}(\Gamma\Sigma_c)/\operatorname{tr}(\Sigma_c + \Sigma_u)$, and the scalar bound is approximate as well: a non-scalar $\Gamma$ can make $\operatorname{tr}[(\Gamma - I)\Sigma_c(\Gamma - I)^\top]$ larger than $(1 - \hat{\rho}_{2SLS})^2 \operatorname{tr} \Sigma_c$. What matters for this gain is the size of the departure from $\Gamma = I$, not its significance. These are population values: the formula takes the two plates' states and readings as uncorrelated, with equal covariances, which line-centring meets only approximately and pairs within one processing batch need not meet (Sec. Ext. 3.2), and estimation error in $\hat{\Gamma}$ and $\hat{\Sigma}$ can make identify-then-denoise worse than subtraction, as on U2OS. The observed differences are of the small order that the plug-in implies but do not match its value: on PC3 and MCF7 they are resolved below $0$, with point gains between the plug-in's and the bound, and the plug-in value lies outside every observed interval. Scored as the addendum registered it, as the predictions of regime S on every line, the scalar plug-in holds 10 of the 12 claims, as many as the rule: it misses on 2 of the 3 lines (PC3 and MCF7) and gets only U2OS fully right. Its values for identify-then-denoise and subtraction against no correction also lie outside the observed intervals (it overstates the removal), and the cross-line order of its predicted gain over subtraction is not the observed one. It got the size class of that gain right, not its value. *An equivalence reading (post hoc).* The registered tie was a point null, an interval containing $0$, which with this many pairs almost any true difference fails. Read instead as equivalence, with each line's bound as the margin, the interval of identify-then-denoise minus subtraction lies inside $\pm$bound on U2OS and MCF7 but not on PC3 (PC3: $-0.0079$ to $-0.0025$ against $\pm 0.0064$); this reading enters no tally (App. O). *Secondary readings and deviations.* Positive-control compounds (Bortezomib and MG-132) hold most of the pairs on PC3 and MCF7, and a single compound holds a large share of those on U2OS. With plates instead of batches as clusters, and separately without such dominant groups, the tally of hits is unchanged; under the registered summary the U2OS claim against subtraction also holds. The truths were computed by a faster path through the same functions, fixed in a dated amendment before any truth existed and with exact parity on the stored A549 pairs; a bug in the descriptive point levels (not in the registered readings) was fixed before any truth output was written (App. O).

##### Ext. 6.5 Tahoe prediction: development validation and the sealed test

**Development validation: highest $r_{line}$ point estimate, below the drug mean on $gap_w$.** The full-prediction columns of Table S6 ($r_{line}$, gap and MSE) score the whole predicted profile, plate part included (Sec. Ext. 5). These development-validation rows were used during development, also for model selection (Table S6), so the ranking is a development result, not a confirmatory one. Our model reaches $r_{line} = 0.400$ and MSE 0.0292 (Table S6; against the drug mean $+0.102$ $[+0.097, +0.106]$ and $-0.0049$ $[-0.0054, -0.0043]$). Its $r_{line}$ is the highest point estimate of the compared predictors, level with our model without the drug signature. On both metrics it does better than CPA, scGen and State in point estimate (higher $r_{line}$, lower MSE), with no paired interval against them. On the drug-specific $gap_w$ it trails the drug mean ($-0.0066$ $[-0.0111, -0.0022]$), as on the sealed test. The two-way additive model, a drug effect plus a line effect with no line-specific drug response, already reaches most of the $r_{line}$ lead over the drug mean (Table S6). The linear skeleton ties it on these rows (paired difference stored with the validation scores: $gap_w$ $-0.0005$ $[-0.0020, +0.0009]$, $r_{line}$ $-0.0005$ $[-0.0011, +0.0002]$; its MSE is lower, $-0.00037$ $[-0.00043, -0.00031]$). We have no paired interval of our model against the two-way model: it would need the per-row validation scores, which stay sealed. The ablations below remove one part from the ablation baseline, our model without its measured drug-signature input (App. Table S63). Without the kernel proximal moment (the training loss that asks the model's residuals to be unrelated to the instrument $Z$, as in (S3)) the model reaches the same $r_{line}$ (0.400). Without the boundary losses $\mathcal{L}_T$, $\mathcal{L}_0$ and $\mathcal{L}_c$ (run V4_nobc) it collapses to its skeleton ($r_{line}$ 0.377, $gap_w$ 0.090, vs 0.399 and 0.118 for the baseline with them; one seed each). Over 5 training seeds on an inner split of the training rows (post hoc; App. R), our model keeps its lead over the drug mean on $r_{line}$ for every seed and beats it on $gap_w$ for none (one seed is below it, the others show no clear difference).

**Table S6: Development-validation Tahoe rows, not the sealed test** (1,751 rows, one line in one well; 302 drugs; scored during development, before the seal; evidence tier: pre-registered on development data). These rows also served model selection: 74 distinct models, ours and the baselines, were scored on them in 159 scorings before the seal, CPA's early stopping and State's checkpoint choice read their cells, and the Kronecker model's hyper-parameter choice drew $\mathrm{gap}_w$ references from them (App. C.8). Means over drugs with 95% drug-bootstrap intervals, which cover drug sampling only, not retraining (Sec. Ext. 5); last column: paired difference to the drug mean. $r_{\mathrm{line}}$: line-centred full-profile correlation, plate included; $\mathrm{gap}_w$: drug-specific, plate cancelled (Sec. Ext. 5). Our model is set in bold to find it, not to mark a winner. MSE: the squared error over genes of each row, averaged like the other columns (per-drug means, then the mean over drugs), with its 95% drug-bootstrap interval. Sealed-test contrasts: App. Table S59. *Rows.* Two-way additive: the reading $W_u$ plus a drug effect and a line effect, fitted to the training shifts $Y_r - W_u$ by alternating means, with no line-specific drug response. Linear proximal bridge: the linear skeleton $s_r$ of (S7) alone, that is drug and line effects plus the plate term $(\hat{\Gamma} - I)w_u$ of the 2SLS bridge pulled toward $I$ by a ridge. Proximal Kronecker, full: kernel ridge regression of the plate-corrected shifts on the (drug, line) grid with the kernel $K_{\mathrm{drug}} \otimes K_{\mathrm{line}}$ (drug views; measured line effects; Sec. Ext. 4), plus the same plate term; drug part: that fit without its component common to all drugs ($J_{\mathrm{drug}} \otimes K_{\mathrm{line}}$, the line effect) and without the plate term. CPA, scGen and State (from scratch): the published models trained on our training groups, State without a pretrained checkpoint. Our model, no drug signature: our model without its measured drug-signature input (the ablation baseline of App. Table S63). Row names are those of the registered runs; the main paper calls the linear proximal bridge the linear skeleton and the proximal Kronecker model the Kronecker model (App. W.1). gap: $\mathrm{gap}_w$ with the line mean $m_l$ in place of $W_u$, $\mathrm{gap}(r) = \mathrm{corr}_g(\hat{Y}_r - m_l,\, Y_r - m_l) - \mathrm{mean}_{j \in \mathcal{O}(r)}\, \mathrm{corr}_g(\hat{Y}_r - m_l,\, Y_j - m_l)$. [‡]The drug part omits line and plate terms; its full-prediction columns are not comparable. Source: ledger imports[L] of the validation scores (GPU and external models; App. X).

| | | full prediction | | | drug-specific component | |
|---|---|---|---|---|---|---|
| Model | Family | $r_{\mathrm{line}}$ ↑ | gap↑ | MSE↓ | $\mathrm{gap}_w$ ↑ | $\Delta\mathrm{gap}_w$ vs drug mean |
| Drug mean | simple | 0.298 [0.286, 0.311] | 0.071 [0.058, 0.084] | 0.0341 [0.0325, 0.0359] | 0.127 [0.116, 0.138] | (reference) |
| Two-way additive | simple | 0.378 [0.366, 0.390] | 0.064 [0.052, 0.077] | 0.0316 [0.0302, 0.0333] | 0.091 [0.080, 0.103] | -0.036 [-0.041, -0.032] |
| Linear proximal bridge | ours, linear | 0.378 [0.366, 0.389] | 0.065 [0.053, 0.077] | 0.0313 [0.0299, 0.0329] | 0.091 [0.079, 0.103] | -0.037 [-0.041, -0.032] |
| Proximal Kronecker, full | ours, kernel | 0.385 [0.374, 0.398] | 0.066 [0.054, 0.079] | 0.0302 [0.0289, 0.0316] | 0.093 [0.080, 0.105] | -0.034 [-0.039, -0.029] |
| Proximal Kronecker, drug part[‡] | ours, kernel | 0.298 [0.284, 0.312] | 0.072 [0.058, 0.086] | 0.0335 [0.0321, 0.0351] | 0.148 [0.135, 0.160] | +0.020 [+0.017, +0.024] |
| CPA | published | 0.235 [0.220, 0.249] | 0.004 [-0.010, 0.017] | 0.0372 [0.0350, 0.0399] | 0.013 [0.008, 0.019] | -0.114 [-0.123, -0.105] |
| scGen | published | 0.284 [0.271, 0.297] | 0.052 [0.040, 0.064] | 0.0335 [0.0320, 0.0352] | 0.153 [0.139, 0.166] | +0.025 [+0.020, +0.031] |
| State (from scratch) | published | 0.290 [0.274, 0.307] | 0.086 [0.071, 0.103] | 0.0369 [0.0358, 0.0381] | 0.108 [0.091, 0.125] | -0.019 [-0.030, -0.009] |
| Our model, no drug signature | ours, neural | 0.399 [0.387, 0.411] | 0.090 [0.078, 0.102] | 0.0293 [0.0282, 0.0306] | 0.118 [0.106, 0.131] | -0.009 [-0.013, -0.004] |
| **Our model** | ours, neural | 0.400 [0.389, 0.412] | 0.091 [0.080, 0.104] | 0.0292 [0.0281, 0.0305] | 0.121 [0.108, 0.134] | -0.007 [-0.011, -0.002] |

**The registered candidate lost in the sealed test (confirmatory).** The one confirmatory result of the predictor part is a loss. In the one sealed-test look (the test rows were scored once, after the variant was chosen) the registered candidate, the shallower separable variant (chosen among the separable variants by the registered mechanical rule; Sec. Ext. 4), had a lower $\mathrm{gap}_w$ than our model and the drug mean (candidate minus our model $-0.0163$ $[-0.0191, -0.0137]$; candidate minus the drug mean $-0.0228$ $[-0.0282, -0.0177]$; App. Table S59).

**Sealed test, our model (post hoc, descriptive): higher $r_{\mathrm{line}}$, lower $\mathrm{gap}_w$ than the drug mean.** Our model was scored in the same sealed-test look, which was registered for the separable variant (previous paragraph). Its contrasts with the drug mean, the linear skeleton and the Kronecker model were computed afterwards from the logged per-row scores of the same look, with no new look and no target re-read (post hoc, descriptive; App. Table S59). Against the drug mean, our model has a higher line-centred full-profile correlation, $r_{\mathrm{line}}$ $+0.104$ $[+0.099, +0.109]$, but a lower drug-specific $\mathrm{gap}_w$, $-0.0065$ $[-0.0116, -0.0012]$. Most of the $r_{\mathrm{line}}$ lead is already reached by the linear skeleton, which has a drug effect, a line effect and a linear plate correction but no network (our model minus the linear skeleton: $+0.024$ $[+0.021, +0.028]$; minus the full Kronecker model: $+0.018$ $[+0.014, +0.021]$).

**Exploratory and further readings.** On the inner split of the training rows (post hoc), longer training and a contrastive loss give a single (non-ensemble) model of ours above the drug mean on $\mathrm{gap}_w$ ($+0.0052$ $[+0.0004, +0.0103]$). It is the best of several exploratory runs (App. V), so it is a lead for a later test, not a confirmed gain. The one look at the validation rows after their seal (pre-registered; the rows had been used in development before the seal) is in App. Table S60; Systema-style centring (scoring shifts from the mean of all perturbed rows instead of from the control [Viñas Torné et al., 2026]) and the dilution of $\mathrm{gap}_w$ (a prediction that also gets right the part shared by all drugs of the unit has a smaller $\mathrm{gap}_w$; App. Prop. S2) are discussed in App. S.1.

#### Ext. 6.6 Unseen drugs and published benchmarks

For unseen drugs, drugs held out in leave-drug-group-out folds so that none of their rows enters the fold's fit, the drug effect $a_d$ in the skeleton must be predicted from drug views: descriptions of a drug available before it is screened, such as its targets or reference expression signatures. On $\mathrm{gap}_w$ the gain comes from the skeleton's predicted drug effect, not from the network. The Kronecker posterior (the proximal Kronecker model of Sec. Ext. 4, which borrows from similar drugs and similar lines) scores above kernel ridge on drug views (a regression that predicts a new drug from training drugs weighted by their similarity on the views; $+0.0072$ $[+0.0046, +0.0101]$), and the separable variant of our SDE, trained on the Kronecker skeleton, adds no clear gain ($+0.0018$ $[-0.0017, +0.0049]$). On published benchmarks the Kronecker model scores above the perturbation mean (the average response over the training perturbations) on scGen/CPA context transfer (predicting a perturbation in a cell type where it was not seen; Pearson correlation of predicted and observed shifts, $+0.034$ $[+0.021, +0.049]$) and on GEARS' unseen genes (genetic perturbations of genes never perturbed in training; $\mathrm{gap}_w$, $+0.164$ $[+0.157, +0.172]$). Our model (the SDE) shows no clear difference from the perturbation mean on context transfer ($-0.008$ $[-0.017, +0.001]$) and is below it on the perturbation-specific $\mathrm{gap}_w$ of the Replogle–Nadig few-shot cell-line transfer [Replogle et al., 2022, Adduri et al., 2026] ($-0.0155$ $[-0.0214, -0.0094]$); details in App. S.2 and App. Table S64. Evidence tier of the $\mathrm{gap}_w$ comparisons of this subsection: pre-registered on development data. The cell-distribution results of Sec. Ext. 6.7, where our model sits on the kernel-ridge skeleton, are exploratory. The folds are transductive in drug features (the drug embedding and the drug kernels are computed from every bench drug's features, held-out drugs included) and in settings chosen once on data that include the held-out drugs' training rows (the ridge and step count of the skeleton's plate bridge, and the Kronecker hyper-parameters of the development bench); every parameter fitted to responses is refit without the fold's drugs (App. Table S18).

#### Ext. 6.7 Predictor results on unseen drugs: cell distributions (exploratory)

This subsection extends the unseen-drug paragraph of the main paper's Sec. 5.4. Everything in this subsection is exploratory and uses development data only: held-out drugs are scored on their rows of the training split (Sec. Ext. 5), and no validation or test row was read. A written plan fixed the comparisons and decision rules before the runs but stated no predicted outcome; it fixed the shifted control cloud, the split of the gain into a mean part and a cloud part, and both permutation controls, and the other comparators were added post hoc. On the leave-drug-group-out folds of Sec. Ext. 6.6, where the basis, the bridge, the drug and line effects and the network are refit on each fold's seen drugs, we ask whether our dynamics model (Eq. (S7)) predicts the *distribution* of an unseen drug's treated cells better than maps without dynamics that get the same drug information (the drug effect $\hat{a}_d$ that the drug regression predicts from the drug's features; Fig. S3; primary drug set: held-out drugs without a near-identical twin compound in another fold). On energy distance (a distance between the predicted and the observed cloud of cells; lower is better) its simulated cells beat the control cells shifted to the drug regression's mean, a static mean network and a single-step transport map in the runs of Fig. S3. Over 4 training seeds (post hoc; App. R, Table S58) only the first of these gains holds in every seed (4/4); the gains over the static network and the single-step map hold on the seed average ($-0.0099$ $[-0.0189, -0.0007]$ and $-0.0044$ $[-0.0075, -0.0013]$) but in 2/4 and 1/4 seeds individually (each seed paired with its own comparator run). Against the shifted cloud the gain comes mostly from a better mean. With $\mathrm{ED}_{\mathrm{mean}}$ the energy distance of the control cells moved to the model's own mean, the gain $\mathrm{ED}_{\mathrm{model}} - \mathrm{ED}_{\mathrm{shift}}$ splits exactly into a mean part $\mathrm{ED}_{\mathrm{mean}} - \mathrm{ED}_{\mathrm{shift}}$ and a cloud part $\mathrm{ED}_{\mathrm{model}} - \mathrm{ED}_{\mathrm{mean}}$; the cloud part is scored at the model's own predicted mean and so is not a test of shape (App. T.3). But a drug-free offset of the unit (its mean residual around the drug regression on the seen drugs, shrunk toward zero and the same for every drug of the unit), added to the drug regression, beats the model, also when the model is trained with this offset in its skeleton (post hoc; seed 1; Fig. S3). The model with this offset in its skeleton in turn beats the model in every seed (post hoc; paired within each seed, 4/4; seed average $+0.0269$ $[+0.0218, +0.0321]$; App. R). So the largest error we can correct is not drug-specific. Permuting all drug inputs, the skeleton's included, raises the error, but permuting only the drug embedding across the held-out drugs makes no clear difference (both in every seed), so we find no evidence that the model uses drug information beyond its regression skeleton, and on $\mathrm{gap}_w$ it shows no clear gain over that skeleton ($+0.0020$ $[-0.0018, +0.0054]$). The supported claim is therefore narrow: a distribution-level gain over the shifted control cloud that holds in every seed, and a gain over same-input maps without

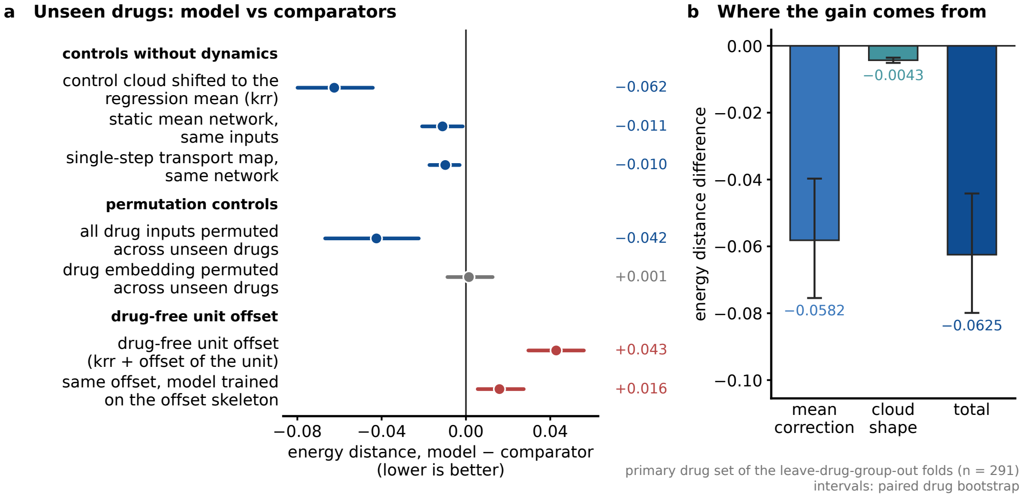


**Figure S3: Unseen drugs: the dynamics model against comparators without dynamics** (exploratory; development data). *Process.* The paper's leave-drug-group-out folds, primary drug set, 95% paired drug-bootstrap intervals (terms defined in the text; contrast definitions in App. P). Blue: the interval excludes zero in favour of the model; red: against it; grey: tie. Values are in the right-hand column of each panel. (a) Energy distance (a distance between the predicted and the observed cloud of cells) of the model's simulated cells minus that of each comparator (lower is better): the control cloud shifted to the drug regression's mean (krr in the panel: kernel ridge regression on drug views), a static mean network and a single-step transport map with the same inputs, the model with all its drug inputs, or only its drug embedding, permuted across unseen drugs, and the drug-free offset of the unit. (b) The gain over the shifted control cloud, split exactly into the mean correction and the cloud part (“cloud shape” in the panel; scored at the model's own mean, so not a test of shape; formula in the text). *Result.* In these runs the model beats every comparator without dynamics on energy distance, mostly through a better mean, but loses to the drug-free offset of the unit, and permuting its drug embedding makes no clear difference (grey). Across training seeds (post hoc; App. Table S58) the gain over the shifted cloud holds in every seed, but those over the static mean network and the single-step map hold on the seed average, not in every seed. Drug views and line context: App. Fig. S9. *Notes.* Exploratory. The rows average training seeds 1–2 of App. Table S58 (single-step map and drug-free-offset rows: seed 1; that table also gives the single-step map and the model trained on the offset skeleton, V5_krr_uo, paired in every seed). Fixed in the plan before the runs: the shifted control cloud, panel (b) and both permutation controls; added post hoc: the static mean network, the single-step map and both drug-free-offset rows. These offset rows are different objects: “krr + offset of the unit” moves the unit's control cells to the drug regression's mean plus the offset $o_u$ (no dynamics), and “same offset, model trained on the offset skeleton” compares our model with $o_u$ added to its skeleton (V5_krr_uo, Table S49) with that same shifted cloud; $o_u$ is the same for every drug of the unit. The permutation controls ask whether the model uses its drug inputs at all.

dynamics that is seed-sensitive (it holds on the seed average and under the annealed noise, and ties under an Ornstein–Uhlenbeck noise schedule, App. T); not drug-specific skill on new drugs. Drug views and line context are in App. Fig. S9, the data and test sets in App. Fig. S6 (its MIX-Seq panels show a design; the only MIX-Seq results of this paper are the exploratory learned-noise comparisons of App. T.1).

### Ext. 7 Discussion, Limitations and Conclusion

This section sorts the results by what they support, then states the limits of the audit and what carries over to other screens. It extends the main paper's Sec. 6.

**What the evidence supports.** This paper is a worked audit of one screen, Tahoe-100M. It adds a pre-registered replication of the plate-pair part on a single line of a second screen, L1000, registered after the Tahoe results, and a pre-registered prospective test on 3 further L1000 lines (Sec. Ext. 6.4). It is not a correction validated across screens. Its estimate $\hat{\Gamma}$ of the transfer, and the plate-level bias it implies, are right only as far as a transfer shared by all drugs, (P4), and (M1)–(M3) of Sec. Ext. 3.1 hold, and (M2) is in doubt because the instrument is built from other drugs' outcomes (App. E, App. M). Its plate-pair findings need only that a drug act alike on both plates of a pair (Sec. Ext. 5).

All hold relative to the DMSO positions of this plate layout. They hold for a design with arrayed compounds (a plate map places one drug at one dose in each well), pooled lines (every line in every well) and DMSO wells at fixed positions; pooled genetic screens, where the perturbation is assigned to single cells rather than to wells, do not have this structure. Within that scope, and each with its evidence tier, the audit sorts its results as follows (numbers: Sec. Ext. 3.1 and Sec. Ext. 6.1–Ext. 6.7). *What holds.* (a) In the test pre-registered on fresh plates (the new plates), identify-then-denoise has a lower error than no correction by line; read post hoc, this also holds at the plate level and under the ratio of summed errors (which weights each pair by the size of its true difference; the registered summary is the mean of per-pair ratios). Its qualifiers: the gain over subtraction holds by line only (under the ratio of summed errors it is small on Adagrasib and Afatinib and large only on the MEK inhibitors); it ties a supervised scalar (which has the lower error under the ratio of summed errors); 85% of those pairs are one compound; and on pairs at different wells it shows no clear difference from no correction. Post hoc, the median of the plate's other drug wells also beats no correction on the new plates at the plate level. It has a lower point error than every DMSO-based correction there. Its lead over identify-then-denoise is resolved at the plate level only under the ratio of summed errors, uncorrected for multiplicity, and it measures effects against the plate's median drug rather than against DMSO; on the development plates that median drug is far from inert, and on the new plates further still, although there its difference between the two plates of a pair is small (post hoc; Sec. Ext. 6.1). The L1000 replication reproduces these plate-level gains over no correction (for identify-then-denoise under the ratio of summed errors only), and the prospective test finds them on each of its lines, all on per-plate-normalised profiles (Sec. Ext. 6.4). (b) Clustered at the plate, the registered test of $\Gamma = I$ is inconclusive at this design, while a post hoc one-restriction reading, $\hat{\rho}_{\mathrm{2SLS}}$, puts the scalar transfer below full on the development plates (calibrated $p$ 0.0092) and recurs with a similar point estimate on the new plates (calibrated $p$ 0.034, 0.103 after Holm over the one-restriction readings computed there); the trace moment and $\hat{\rho}_{\mathrm{tr}}$, the factor the correction applies, are unresolved on the new plates, and $\hat{\rho}_{\mathrm{tr}}$ on the development plates too (Sec. Ext. 3.1). On the exploratory union of both plate sets the scalar model with (M1)–(M2) is rejected, which points to a non-scalar transfer or to dose- or class-dependent other-drug effects in $Z$. A class-excluded instrument (post hoc), run on the development plates and on L1000 A549 but not on the union, moves $\hat{\rho}_{\mathrm{2SLS}}$ by $-0.02$ jackknife standard errors on the development plates ($-0.03$ on L1000 A549); the class-excluded $\hat{\rho}_{\mathrm{2SLS}}$ lies below every draw of a placebo that removes as many drugs at random, the frozen rule's sign of a class-specific component. Judged by the size of the shift, on the development plates it is detectable only for the trace summaries ($p = 0.0099$; App. M), and every shift is far below one standard error. The check thus finds the within-class route too small to matter on the development plates (it does not test associations through the other strong drugs of a plate's library), but it does not decide between these explanations where the rejection occurs (Sec. Ext. 3.1). (c) The plate-level reading, the ratio of summed errors, the plate-pair truths and the sealed looks are the checks that exposed the results of the next groups. *What is not settled.* (d) Whether plain DMSO subtraction beats no correction. Under the registered summary it is worse on the development pairs and on the new plates (whose evaluation was pre-registered, although this contrast was not among its registered decisions); on the new plates the excess comes mostly from pairs with small true differences and from the MEK inhibitors, whose truth is itself in doubt. Under the ratio of summed errors it is better by line on the new plates (post hoc; Prop. S1(iv) gives the condition). Neither is resolved at the plate level (post hoc readings). It lowered the error on one same-well replicate plate pair, where identify-then-denoise does not beat it (under the ratio of summed errors subtraction has the lower error there). At different wells it is far above no correction under the registered summary and shows no clear difference from it under the ratio of summed errors. Whether subtraction helps on Tahoe is therefore not settled; on per-plate-normalised L1000 profiles it removes most of the plate difference under the ratio of summed errors (item (i) below). *What is not supported.* (e) The registered prediction built on the split-cell reliability, which counted well-to-well variation as signal; and the registered predictions of a gain of identify-then-denoise over subtraction on the replicate plates and of a larger gain on the new plates than on the development pairs. (f) Drug-specific skill of the predictor. Our model's lead is on full prediction ($r_{\mathrm{line}}$, which credits the plate term); it trails the drug mean on the drug-specific $\mathrm{gap}_w$ on the development-validation rows and, post hoc, on the sealed test rows; and the registered separable variant scored below both our model and the drug mean on $\mathrm{gap}_w$ in the one confirmatory look. (g) Post hoc, not a registered prediction: a plate-pair gain from identification. $\hat{\Gamma}$ adds no gain beyond one shrink factor, and under the ratio of summed errors the Wiener filter with $\Gamma = I$ errs less than identify-then-denoise on the new plates. (h) The hypothesis that the test of $\Gamma = I$ and the reliability of the DMSO reading tell which correction a screen needs: the registered rule built on it was not supported prospectively (Sec. Ext. 6.4), and we withdraw it. *What depends on the screen.* (i) By the registered rule no L1000 replication claim fails at the primary time point (Table S4). Read post hoc, subtraction beats no correction on L1000 except under the registered summary in the primary 24 h slice, an unresolved estimate (Sec. Ext. 6.4). What depends on the screen is the following. Whether subtraction beats no correction under the registered summary: not on Tahoe; on L1000 on cross-batch pairs, at 6 h and on the prospective lines. How much it gains under the ratio of summed errors: most of the plate difference on L1000, unresolved at the plate level on Tahoe. The transfer: $\hat{\rho}_{\mathrm{2SLS}}$ is near 1 on every L1000 line and time point, with $\Gamma = I$ not rejected on A549 at 24 h and on PC3, but rejected with no scalar fit on A549 at 6 h and on U2OS and MCF7; on Tahoe it is below full only under a post hoc reading. And the gain from shrinkage, which needs a noisy reading. Read post hoc, Prop. S1 is consistent with the size class of what these lines show, but there it made only easy predictions. Its sign condition, evaluated before any truth, was met trivially (sides 0.007 against 0.968 on A549), and with the reliability and the transfer near 1 its scalar plug-in put the difference between identify-then-denoise and subtraction near zero, as any analysis at these values would; the choice between them hardly matters there. Scored as registered (a tie on every line), the plug-in missed on 2 of the 3 lines, its values lie outside every observed interval, and no line with a noisy reading was tested. *What is open.* The source of the extra shrink factor of (g) (a transfer below full, an overstated reliability or the DMSO wells’ position) is not separated by these data; the position reading is a conjecture; and the unseen-drug result is exploratory and uses development data only: its distributional gain over models without dynamics holds under the annealed noise, across training seeds only on their average (App. R), and ties under Ornstein–Uhlenbeck noise (App. T), and the drug regression plus a drug-free offset of the unit gives cells closer to the observed ones than our model does (Fig. S3). An exploratory post hoc check of the cell distributions suggests why shape must be scored at the true mean: on Tahoe the change of shape beyond a translation is a small share of the treated-versus-DMSO energy distance, which, computed in the model’s latent space on the cells of one well, has little power to detect shape differences (so this share bounds what it can credit to shape); the one shape that helps at the true mean is the line’s, the same for every drug; and apparent drug-specific shape gains at a predicted mean behave like variance inflation that hedges the error of the mean (App. T.3). Above all, every result not repeated on L1000 comes from one screen.

**Lessons for trustworthy evaluation.** The audit does not depend on cells, so we state it in general terms. Its transferable parts are a testable transfer from a reference to the target, estimated as a bias shared by all treatments (a plate-level bias, whose double-negative-control reading is only approximate here; App. E); a truth that needs no correction model; a check that the summary of paired errors, and not only the correction, can decide a comparison, with a model condition for the sign of the ratio of summed errors (met trivially on L1000, and non-trivially only on the Tahoe new plates, where the observed sign agrees by line but is not resolved at the plate level); a prospective test of any rule that picks a correction from diagnostics; and a protocol of registration, seal, single look, look ledger and traced build. Our rule was not supported on the claims it exists for. Prop. S1 was tested there only where it is easy: its sign condition held trivially, and its scalar plug-in, which put the difference near zero, missed on 2 of the 3 lines as registered.

**Preconditions.** It needs (C1) a reference measurement that the confounder shifts, not necessarily by the same amount as the target, but that the treatment cannot reach (here the DMSO wells, $W_u$); (C2) a second proxy of the confounder whose noise is separate from that of the reference and of the target (here the other drugs’ wells, $Z_{u,-d}$); (C3) replicates inside the reference, so that its noise can be measured without a target (here the unit’s DMSO wells); (C4) a truth that needs no proxy, in which the treatment cancels (here plate pairs and replicate plates); and (C5) held-out data kept unread until every choice is fixed.

**Recipe.** (i) Test whether the transfer is the identity, resampling at the level of the confounder (here the plate, not the drug), and read every comparison of corrections at that level too. (ii) If the reference is used, shrink it by a reliability measured from its own replicates, at the level at which its noise enters (here wells: the split-cell reliability was overturned, Sec. Ext. 6.1); when that reliability and the transfer are near 1, Prop. S1 predicts that neither shrinkage nor identification adds much to subtraction, as on L1000 (Sec. Ext. 6.4). Choose between subtraction and a denoised, transferred reading by the predicted size of the gain, the plug-in and the bound of Sec. Ext. 6.4, not by whether $\Gamma = I$ is rejected (a lead from our rule that was not supported, not a tested rule), and register a predicted tie as equivalence within such a margin, not as an interval containing 0. (iii) Score the second proxy itself as a correction (here the median of the plate's other drug wells, the lowest point error of Table S2, post hoc), and state its reference (here the plate's median drug, not DMSO). It is valid when few treatments per plate have an effect and the libraries are balanced across plates, so measure $\nu$, the median effect of the other treatments inside the proxy, before relying on it: its level against the reference (here the median drug was far from inert on both plate sets) and its difference between units against the plate term on proxy-free pairs (here small on the one replicate plate pair, where it cancels by design, unresolved on the other development pairs, $0.454$ $[-3.724, 4.633]$, and small on the new plates, $0.023$ $[-0.164, 0.211]$; Sec. Ext. 6.1). The truths measure only the difference, not the change of reference. (iv) Score every correction on the proxy-free truths, with a summary that pairs of near-zero truth cannot dominate (report the ratio of summed errors next to the mean of per-pair ratios). (v) Score specificity against alternatives that share the confounder: $\mathrm{gap}_w$ compares a prediction with other drugs of the same unit, so a prediction that knows only the plate earns nothing. (vi) Print every number from stored files with traced provenance. (vii) As a precaution we have not tested, scatter the control wells over the plate, away from its edge, at the same positions on every plate, so that the reference measures the plate rather than a position [Lundholt et al., 2003, Mpindi et al., 2015]. The main paper (Sec. 6) states this recipe in short form with its own numbering. Its step (vi), a registered margin for a predicted tie, is part of (ii) here, and so is the check it suggests as a lead: whether the main paper's bound (Eq. (S11), App. A.1) leaves a gain worth choosing for. Steps (vi) and (vii) here are not among its steps. The sealed split, the freezing of each prediction before its result was computed, and step (vi) here follow the logic of pre-registration, which separates tests of predictions from postdictions and can be used, with care, on data that already exist [Nosek et al., 2018]. They also follow the logic of blind analysis, which hides the answer until the analysis is fixed [Klein and Roodman, 2005, MacCoun and Perlmutter, 2015]. The 159 scorings of the development-validation rows before their seal were the kind of adaptive reuse that a reusable holdout is built to control [Dwork et al., 2015]; our seal only ended it. The audit is internal in the sense of Raji et al. [2020]: the developers ran it, so its value rests on the dated documents it leaves.

**Failure modes.** App. G derives the departures that matter. A term shared by the reference's replicates but absent from the target (here a DMSO-only term, such as a position effect of the DMSO wells that varies from plate to plate) leaves the instrument valid but makes the reliability too high. A term shared by the target and the second proxy but absent from the reference (a drug-well-only term) biases the transfer itself. A cause that differs between the reference and the target, so that neither proxy carries it, stays open: here the well position, which the plate map also sets (Sec. Ext. 6.2). A truth that cancels the treatment also cancels any treatment component shared by both units, so it scores only the plate part of a correction and cannot tell a DMSO-referenced correction from a median-referenced one. And the mean of per-pair ratios lets pairs with almost no true difference decide a comparison: there any nonzero correction looks large.

**What a naive pipeline would have reported.** The default correction, plain subtraction, would have been kept, although on these pairs no plate-level reading shows it better than doing nothing; scoring only corrections built on the reference would have missed the correction with the lowest point error here, the plate's other drug wells (post hoc); and a single summary of the pairs would have hidden that the sign of subtraction's difference from no correction depends on how pairs are weighted. The full-profile correlation $r_{\mathrm{line}}$, which credits the plate term, ranks our model above the drug mean, while $\mathrm{gap}_w$, whose same-unit references cancel the plate, ranks it below. On unseen drugs a distribution score rewards signal that is the same for every drug of the unit, which is why a drug-free offset of the unit beats our model on energy distance. A split keyed on drug labels counts salt forms of one compound as different drugs, so some held-out rows had a twin in training, a form of leakage between training and evaluation data [Kapoor and Narayanan, 2023]; we found it during development, before either sealed look, and the registered primary analysis of each look excludes the affected rows, but the development-validation rows of Table S6 still include them (App. B.1).

**Mappings outside biology (proposed, not tested).** In multi-site medical imaging the scanner site is the confounder. Phantom scans (scans of a test object of known make-up) taken at a site play the role of $W$: the site shifts them, and no patient's condition reaches them. Other patients scanned at the site play the role of $Z$, repeat phantom scans give the reliability, and the same person scanned at a pair of sites gives a truth in which the person cancels, like a plate pair. Whether the site moves patient images exactly as it moves phantom images is the question $\Gamma = I$, and the analogue of (M2) fails if sites see different mixes of cases. In online experiments where arms launched at different times share one control arm, the period is the confounder: the control arm in the same period plays $W$, the arms of other experiments running in that period play $Z$, random halves of the control arm (an A/A split) give the reliability, and the same arm run again in a later period gives a truth in which the treatment cancels. Each mapping needs its own check of the analogues of (P0)–(P4) and (M1)–(M3).

**What this audit does not guarantee.** *What “auditable” means here.* Every printed number can be traced to a stored file, every registered decision to a dated entry of the pre-registration file, and every look at a sealed set to a dated row of the look ledger (App. Table S76), by someone with access to our internal repository. A third party cannot yet check them: the code, the pre-registration file (dated by its authors, with no external timestamp, so “pre-registered” in this paper means author-registered) and the per-row prediction files of the sealed looks are not public at the time of writing. *Traceability is not correctness.* The build checks that every printed number comes from a stored file, not that the code that wrote the file is right or that the set of reported analyses is complete. One input is traceable only as a file: the script that wrote the stored drug fingerprints was not kept, so their radius is inferred from the other fingerprint calls of the code base (App. P). *The seal is self-imposed.* Tahoe-100M is public, and no one independent of the analysis held the sealed targets. The files that define the sealed sets sat on the same file system as the analysis, readable by the account under which the AI tools ran (see the GenAI Usage Disclosure of the main paper). The controls were procedural: a written rule and code guards. The rule, in force from the validation seal (2026-10-21), was never to open those files and never to score validation or test rows outside a registered look. The code guards: the development bench never loaded the test groups, and every run of the release repository on the Tahoe bench sets the target of every non-training row to missing before any fit or score (App. D and App. C). *The intervals are incomplete.* The plate-pair intervals resample drugs or lines and treat the plate design (which drug sits on which plate) and the estimated $\hat{\Sigma}_c, \hat{\Sigma}_u$ and bridges such as $\hat{\Gamma}$ as exact. The leave-one-plate-out readings account for pairs that share a plate, but with 6 development and 8 new plates they detect only large differences (Table S2) and, on the development plates, reject too often (simulated size 0.083–0.118 with heterogeneity; Sec. Ext. 5). No Tahoe interval includes the variation between training seeds: the registered neural decisions rest on the first training seed (three-seed means reproduce them), and each ablation rests on a single seed. Post hoc, on an inner split of the training rows whose hold-out also chose the checkpoints, the predictor’s lead over the drug mean on $r_{\text{line}}$ and over the linear skeleton holds for each of 5 seeds, and on $\text{gap}_w$ no seed beats the drug mean (one falls below it; App. R); this study scores training rows only, so it adds no seed variation to the intervals of the development-validation or sealed test rows. On the same split, a post hoc training weight that down-weights units with noisy DMSO readings made the predictor worse (App. R). On the unseen-drug folds a post hoc seed study (App. R) finds the gain over the shifted control cloud in 4/4 seeds, and the gains over the static network and the single-step map on the seed average but not in every seed (2/4 and 1/4 seeds, each paired within its seed; Sec. Ext. 6.7). It too scores training rows, so it adds no seed variation to any interval of the sealed rows.

**Limitations.** *The identification step does not lower the plate-pair error beyond shrinkage here.* Its gain over a shrunk DMSO reading is one extra shrink factor (under the ratio of summed errors not even that), whose source this screen does not separate: a transfer below full, a reliability overstated by a DMSO-only term (the post hoc bound is inconclusive) or the layout of the DMSO wells (Sec. Ext. 3.1, Sec. Ext. 6.1). The median of the plate’s other drug wells has a lower plate-pair error than identify-then-denoise (a point comparison under the registered summary, resolved at the plate level only under the ratio of summed errors and uncorrected for multiplicity; Table S2). On L1000, under the ratio of summed errors, neither $\hat{\Gamma}$ nor shrinkage has much to correct, as Prop. S1 implies when the reliability and the transfer are both near 1 (Sec. Ext. 6.4). We keep identification as a test of how the plate reaches drug wells, not as a guide to the choice of correction. *One screen, a partial replication and a prospective test.* Every result except those on L1000 comes from Tahoe-100M; the qualifiers of the L1000 results are stated once, in Sec. Ext. 6.4. (i) *Selection and breadth*: identify-then-denoise was chosen post hoc among the estimators we compared on the development pairs; its new-plate test is pre-registered, but 85% of those pairs are Adagrasib, a compound whose rows on those plates the earlier held-out-compound test had already used (Sec. Ext. 6.1), and the pairs of the other drugs lie on 4 plate pairs. (ii) *Scope*: the denoiser does not yet help any predictor (inside our model’s skeleton it lowered $r_{\text{line}}$ slightly; Sec. Ext. 6.3), and the drift $b_t$ of the SDE (S7) is not identified: Tahoe has no time course, so the data fix where the cells end up but not the path that took them there [Weinreb et al., 2018]. (iii) *Graph*: identification relies on a $\Gamma$ shared across drugs (P4), with (P0)–(P3) and (M1)–(M3). A fuller causal graph (App. N) adds the well position and survival selection (only cells that survive the drug are measured), and shows that $W_u$ and $Z_{u,-d}$ do not cover position effects, which differ between a drug well and the unit's DMSO wells (see (P0)). In the pre-registered replicate-plate and different-well tests (Sec. Ext. 6.2), subtraction lowered the error on one same-well replicate plate pair, and a well-position proxy (a negative-control outcome from the same well on other plates) lowered the error on different-well pairs only before Holm correction (post hoc, under the ratio of summed errors, the gain survives Holm at the plate level, with $p$-values not calibrated for the development design). Most different-well pairs involve plate 13, whose DMSO wells sit at different positions from those of the other plates and whose DMSO reading is less reliable. That layout, not whether drug wells share a position, is the one known difference between the same-well and the different-well results, and our layout advice is a precaution, not a tested rule. Limits of the neural runs and the leakage audits are in App. B.1.

**Future work.** The pipeline handles the plate as an additive shift shared by all drugs before the network is trained: the SDE starts from the unit's own DMSO cells, which carry the plate state, and its skeleton adds the linear bridge correction $V(\hat{\Gamma} - I)w_u$ to a drug effect fitted on plate-corrected shifts, so the network $f$ fits only what this shared shift leaves. This cannot remove plate effects on the spread or shape of the treated cells beyond what the unit's DMSO cells carry, nor a transfer that depends on drug activity. The least active drugs' $\hat{\rho}_{\mathrm{2SLS}}$, closer to full transfer, hints at such a dependence (descriptive; its interval also contains the all-drug estimate; a strain on (P4); Sec. Ext. 3.1). Such residual plate effects could enter the drift and the diffusion as a plate mixed effect estimated jointly with the dynamics. Separating a plate effect from a drug effect, however, needs the same drug at the same dose on several plates. The Tahoe design places essentially each drug dose on one plate (the positivity failure behind (P4)), so this needs screens with more plates per drug dose; and the diffusion itself is not identified from marginal snapshots.

**Conclusion.** Correcting a screen for its plates is a plate-level bias problem with two parts: how far the plate's shift reaches a drug well, which a bridge estimates as a plate-level bias, and how noisy the DMSO reading is, which no identification fixes. On Tahoe, the following corrections beat no correction: identify-then-denoise, pre-registered on fresh plates (the new plates outside the development bench; the plate-level reading post hoc), with most of that evidence on one compound (the registered analysis without it keeps the gain by line, on few plate pairs), and the median of the plate's other drug wells (post hoc); the median measures effects against the plate's median drug, a drug that is far from inert on both Tahoe plate sets and on L1000 (post hoc). Whether plain subtraction helps there is not settled: its ranking against no correction depends on how plate pairs are summarised and is resolved at the plate level under neither summary. Whether drug wells move less than DMSO wells is undetermined: the registered plate-clustered test does not reject $\Gamma = I$ on either plate set, a post hoc one-restriction reading puts the scalar transfer below full on the development plates, and pooling all plates (exploratory) rejects every scalar transfer. Shrinkage is needed, and the identification step adds no plate-pair gain beyond one shrink factor (under the ratio of summed errors not even that). Post hoc, a class-excluded instrument moves the transfer estimate by far less than one standard error: the within-class channel of (M2) is small, although a class-specific shift is detectable; other routes through the plate map are not checked. On per-plate-normalised L1000 profiles (Sec. Ext. 6.4), a pre-registered replication on one line replicates 4 of its 9 claims at the primary time point, and the other 5 keep the Tahoe sign without being resolved. A pre-registered prospective test on 3 further lines, chosen in advance, finds that identify-then-denoise, subtraction and the median of the plate's other drug wells each beat no correction on every line. There the DMSO reading is nearly noise-free and the transfer near full, and subtraction removes most of the plate difference under the ratio of summed errors. The prospective rule that used the test of $\Gamma = I$ and the reliability to choose between identify-then-denoise and subtraction was not supported. The scalar plug-in of Prop. S1, recorded before the truths, put the difference between identify-then-denoise and subtraction near zero, an easy prediction at these reliabilities; its values lie outside every observed interval, and scored as registered it missed on 2 of the 3 lines, as did the rule. Our registered candidate for the sealed test, the separable variant of our model, lost that test. Post hoc, on an inner split of the training rows, our main model (not that variant) keeps its lead over the drug mean on $r_{\mathrm{line}}$ for each of 5 training seeds and beats it on $\mathrm{gap}_w$ for none (one seed falls below it, the others tie); this does not bear on the sealed test. In short, before subtracting controls in a screen with arrayed compounds and DMSO wells at fixed positions, follow the recipe above. Test $\Gamma = I$ with the plate as the resampling unit, as a description of how the plate reaches drug wells rather than as a rule for choosing the correction (that rule was not supported prospectively), and read every comparison of corrections at the plate level too. Estimate the reliability of the DMSO reading from its own wells and shrink by it if it is low; if it and the estimated transfer are both near 1, subtraction is about as good as identify-then-denoise, as Prop. S1 implies. Score the median of the plate’s other drug wells next to any DMSO-based correction on proxy-free truths, after measuring the level of $\nu$ against DMSO and its plate-to-plate difference on those truths. Summarise plate pairs so that near-zero truths cannot dominate, and score drug specificity against other drugs of the same unit ($\text{gap}_w$). As a precaution we have not tested, scatter the control wells over the plate, away from its edge, at the same positions on every plate. What carries over beyond these screens is the audit, with the preconditions and recipe above, rather than a correction shown to work everywhere.

### Part II: Appendices

**Guide to the appendices.** The appendices follow the order of the main paper. Each item names a question that the main paper raises and the appendices that answer it. Part I, the extended text, is cited where it holds a derivation; where it differs from the main paper, the main paper and App. A hold.

- *What did the main paper leave out, and how firm is each claim?* App. A follows the main text section by section and gives the details behind its Secs. 3–5, with the tables and the forest plot of every plate correction. App. B lists every claim with its evidence and tier (App. Table S10) and the limitations that the main paper states only briefly.
- *Which data, splits and models?* (main paper, Secs. 3 and 4) App. A.2 gives the evaluation design in full: the corrections, the pair sets, the summaries, the plate-level test and its calibration, and the evidence tiers. App. C follows each data set from the raw data to the rows that are fitted or scored, and ends with notes on the metrics and the evidence tiers. App. D gives the counts.
- *What does the plate correction assume, and why does it work?* (main paper, Sec. 3; sign rule and bound: Sec. 4) App. A.1 gives the plate-pair derivation (the sign rule and the bound on any gain over subtraction), remarks on the instrument and the noise estimator, and what each part of Proposition S1 assumes. App. E says why the estimator relates to proximal causal inference only approximately. App. F states the conditions and results formally, among them the consistency of $\hat{\Gamma}$ (Proposition S3). App. G compares the estimator with a mixed model. App. H collects further theory, mostly of the predictor, on which no claim of the main paper depends. App. I holds the proofs, among them that of the sign rule, Proposition S1(iv).
- *Does a correction remove the plate difference?* (main paper, Sec. 5.1) App. A.3 gives every estimator, interval and paired test. App. J gives the value of every correction, the plate-level reading of every contrast, the reliability-inflation bound, the replicate-plate and well-position tests and the richer corrections. App. K reads every plate-pair result under both summaries and at the plate level.
- *Do drug wells move as far as DMSO wells, and is the instrument clean?* (main paper, Sec. 5.2) App. A.4 summarises the tests of the transfer and the size of the leak. App. L gives the test of $\Gamma = I$, its diagnostics and the size of the drug signal inside the instrument. App. M asks whether drug placement follows drug strength and rebuilds the instrument without the row's drug class. App. N draws a fuller causal graph of the screen (exploratory).
- *Do the findings hold on another screen?* (main paper, Sec. 5.3) App. A.5 gives the results in full. App. O gives the design, the counts and every registered claim of the replication and of the prospective test.
- *How is the predictor built, and how well does it do?* (main paper, Sec. 5.4) App. A.6 gives its model details, metrics and results in full, with side results. App. P defines every symbol, loss and metric, App. Q gives the implementation and settings, and App. R the inner split and the post hoc seed and weighting studies. App. S holds every predictor table and benchmark, and App. T the noise terms, the reference processes and the shape of the predicted cells.
- *What was registered, when, and with what outcome?* (main paper, Sec. 4) App. U summarises the pre-registration and the look ledger (App. Table S76). App. V gives the protocol and the outcome of each addendum, grouped as in the main paper.
- *What does a code mean?* Every code of a model, baseline, plate correction, score or protocol (V5k, R7, the Kronecker drug part, tw_lin, $\text{gap}_w^{\text{spec}}$, E1.f, …) is defined in the key of App. P.1 (Tables S49–S53); plain meanings are in App. W.1.
- *Background.* App. W explains the main ideas in plain words. It ends with a glossary that maps the names of the main paper onto those of Part I and of the registered runs (App. W.1).
- *Where does each number come from?* App. X traces every number to the file it is read from. It ends with the reproducibility checklist (App. X.1).

#### A Details Behind the Main Text

Each subsection below follows a part of the main text, in the same order: App. A.1 follows Sec. 3, App. A.2 Sec. 4, and App. A.3 to App. A.6 the subsections of Sec. 5. Each gives the full numbers, tests and caveats behind the short statements there, with the forest plot of every plate correction.

#### A.1 Plate pairs, instrument, noise estimator and Proposition S1

This part first gives the plate-pair derivation behind the paragraph ‘Why shrink first, and when subtraction helps’ of Sec. 4, in the quantities of Sec. 3: the best linear predictor, the sign rule and the bound on any gain over subtraction. It then gives, in the order of Sec. 3, remarks on the instrument and the noise estimator, and what each part of Proposition S1 assumes.

**Plate pairs: the derivation behind Sec. 4.** In a plate pair (rows $r_a, r_b$ of one drug dose and line on plates $a$ and $b$) the drug cancels in the difference of the rows, if it acts alike on both plates:

$$\Delta y = Y_{r_a} - Y_{r_b} = \Gamma\,(c_a - c_b) + \xi, \qquad \Delta w = w_a - w_b, \tag{S8}$$

with $\xi = \varepsilon_{r_a} - \varepsilon_{r_b}$ the drug wells’ noise; $\Delta y$ is the truth $D_i$ of Sec. 4. Under (A), with $\Sigma_u$ taken as the average over the two units, the best linear predictor of $\Delta y$ from $\Delta w$ is

$$\Gamma\,\Sigma_c\left(\Sigma_c + \Sigma_u\right)^{-1}\Delta w. \tag{S9}$$

So the transfer must act on the shrunk reading, not on the raw one, as in Eq. (6). The same calculation gives a simple rule for when subtraction helps. Subtraction has a lower expected squared error than no correction if and only if

$$\frac{\mathrm{tr}(\Gamma\Sigma_c)}{\mathrm{tr}(\Sigma_c + \Sigma_u)} > \frac{1}{2}, \qquad \text{which for } \Gamma = \rho I \text{ reads} \qquad \rho R > \frac{1}{2}. \tag{S10}$$

In words: subtraction removes what the reading shares with the drug wells’ plate shift, $\mathrm{tr}(\Gamma\Sigma_c)$, but adds the rest of the reading’s variance. It helps exactly when the shared part is the larger. This is the *sign rule* of Sec. 4 (Proposition S1(iv); proof in App. I). It is about expected squared errors; the ratio of summed errors (RoS, Sec. 4 and App. A.2) estimates their ratio. The same calculation bounds what any better correction can gain. Under (A), no function of the readings $w_a, w_b$, linear or not, can lower subtraction’s expected squared error on a plate pair by more than that error minus the drug wells’ noise $\mathbb{E}\|\xi\|^2$, which is

$$\begin{aligned} &2\,\mathrm{tr}\left[(\Gamma - I)\Sigma_c(\Gamma - I)^\top\right] + 2\,\mathrm{tr}\,\Sigma_u \\ &= \left[(1-\rho)^2 R + (1 - R)\right]\mathbb{E}\|\Delta w\|^2 \quad \text{if } \Gamma = \rho I, \end{aligned} \tag{S11}$$

with $R$ the trace reliability of Sec. 3. The first term is the plate-level bias that subtraction leaves; the second is the noise it adds. So the bound is small when the reading is reliable ($R$ near 1) and $\Gamma$ is close to $I$. Its proof, and its form when the two plates’ states are correlated, are in App. I.

**The instrument.** The median is translation-equivariant, $\mathrm{med}_i(a_i + v) = \mathrm{med}_i(a_i) + v$, and the rows of $\mathcal{R}_{u,-d}$ share $\Gamma c_u$, so under Eq. (1) $Z_{u,-d} = \Lambda c_u + \nu_{u,-d}$ with $\Lambda = \Gamma$ and $\nu_{u,-d} = \mathrm{med}_{r'}(\tau_{d(r')l} + \varepsilon_{r'})$. In covariance form, the matrix of (M3) is $\mathrm{Cov}(\tilde{w}_u, \tilde{Z}_{u,-d}) = \Sigma_c\Lambda^\top$ if $\mathrm{Cov}(c_u, \nu_{u,-d}) = 0$. Without (M2), $\hat{\Gamma}$ of Eq. (5) tends to $\Gamma + \mathrm{Cov}(\tilde{\tau}_{dl}, \tilde{Z}_{u,-d})\,\mathrm{Cov}(\tilde{w}_u, \tilde{Z}_{u,-d})^{-1}$, a bias that with few plates need not average out.

**The noise estimator.** The reading’s noise comes from sampling cells within a well and from differences between wells; we estimate it from the unit’s DMSO data and, for the part between wells, from its line, and the signal from the agreement of the unit’s two DMSO wells:

$$\hat{\Sigma}_u = f_u\hat{T}_l + \hat{S}_u/n_u, \qquad \hat{\Sigma}_c = \widehat{\mathrm{Cov}}\left(W_u^{(1)}, W_u^{(2)}\right). \tag{S12}$$

Here $\hat{S}_u/n_u$ is the sampling noise of the mean of the unit’s $n_u$ DMSO cells, $\hat{T}_l$ the extra covariance between DMSO well means beyond cell sampling, pooled over the line, and $f_u = \sum_j (n_j/n_u)^2$ over the unit’s wells $j$. $\hat{\Sigma}_c$ is the covariance of the unit’s two DMSO well means, pooled over the line: both wells share the plate state, while noise independent between wells does not enter it.

**What Proposition S1 assumes.** Parts (i), (ii) and (iv) need only uncorrelatedness; (A) is the stronger assumption used for (iii) and for reading Eq. (6) as a posterior mean. Part (i) needs no condition on the drug, which cancels in $\Delta y$; the row estimator (5) needs (M2). Part (ii) says that the instrument removes regression dilution from $\hat{\Gamma}$ and the predictor must put it back: the transfer is applied to the posterior mean of the plate state, not to the reading. Part (iv) and the bound (S11) on what any function of $(w_a, w_b)$, linear or not, can gain over subtraction under (A) concern expected squared errors, which the ratio of summed errors of Sec. 4 estimates. The proposition takes the two units' states as uncorrelated; line centring correlates them slightly, and plates of one processing batch can share a state, so the reliability that matters is that of the difference. Proofs are in App. I, the general-prior (Tweedie) form in App. F.1 and the departures that matter in App. G.

#### A.2 Evaluation design in full

This part gives the full definitions behind Sec. 4: the truths and corrections, the pair sets, the summaries, the plate-level test and its calibration, and the evidence tiers. The main text calls the development pairs and plates *selection pairs* and *selection plates*; the supplement keeps the name development pairs and plates.

**Plate-pair truths.** For pair $i$, one drug dose and line on plates $a$ and $b$, the truth $D_i = Y_{r_a} - Y_{r_b}$ is the plate difference plus noise, provided the drug acts alike on both plates (a drug-by-plate interaction, such as survival that depends on the plate, would leave drug effect in $D_i$). A correction predicts $\hat{D}_i$ from the two plates' wells other than the pair's own (on the development pairs the basis $V$, shared by truth and corrections, uses all training rows; App. Table S17): no correction, $\hat{D} = 0$; subtraction, $\Delta w$; *identify only* (a linear bridge), $\hat{\Gamma}\Delta w$; a fitted scalar, $\hat{\kappa}\Delta w$, with $\hat{\kappa}$ the least-squares slope of the truths on $\Delta w$ in the other cross-fitting folds (a supervised calibration that uses targets); the Wiener filter of Eq. (6) with $\Gamma = I$ (*denoise only*), alone or times $\hat{\rho}_{\mathrm{tr}}$; identify-then-denoise, $\hat{g}_a - \hat{g}_b$; and the *other-drug median*, $Z_a - Z_b$, a sample-based plate normalisation. The relative error is $\mathrm{rel}_i = \|\hat{D}_i - D_i\|^2 / \|D_i\|^2$, which is 1 for no correction; lower is better.

**Pair sets.** *Development pairs*: 2,250 pairs of training rows (56 drugs) on 5 plate pairs of the 6 development plates (where all methods were built), dosed at 5 $\mu$M; every estimator is fitted without the pair's drug (cross-fitting over 5 drug folds), and 74% of the pairs lie on plates 6 and 14, the replicate plates (plate 14 repeats plate 6; its replicate groups sit at the same well on both plates, and we infer the same for these pairs). *New plates*: 1,630 pairs (4 drugs, 50 lines) on 28 plate pairs of 8 Tahoe plates outside the development bench, dosed at 0.05 $\mu$M and 0.5 $\mu$M (App. C); the estimators were frozen, the noise covariances re-estimated from the new DMSO wells without targets, and decisions F1–F4 were registered before any pair was read (but Adagrasib's rows on these plates had been used before, in the held-out-compound test of App. V): identify-then-denoise against subtraction (F1), no correction (F2), the fitted scalar (F3) and the target-free scalar $\hat{\rho}_{\mathrm{tr}}\hat{R}_{\mathrm{well}}\Delta w$ (F4; App. V).

**Two ways to summarise pairs.** The registered summary averages the ratios within clusters $c$ (drugs on the development pairs, lines on the new plates), and the ratio of summed errors (RoS), added post hoc on Tahoe (registered for L1000), pools the errors:

$$\overline{\mathrm{rel}} = \frac{1}{C}\sum_{c}\frac{1}{n_c}\sum_{i \in c}\mathrm{rel}_i, \qquad \mathrm{RoS} = \frac{\sum_i \|\hat{D}_i - D_i\|^2}{\sum_i \|D_i\|^2}, \tag{S13}$$

with $C$ clusters of $n_c$ pairs each. Under $\overline{\mathrm{rel}}$ a pair whose truth is near zero, where any nonzero correction has a large ratio, counts as much as a pair with a large plate difference; RoS is the share of the total plate difference that a correction leaves, the sample counterpart of the expected errors of Prop. S1(iv) and of the bound in App. A.1. They answer different questions (a typical pair, the total difference) and can disagree in sign.

**Plate-level test.** Pairs that share a plate share its state, so the independent units are plates. For a contrast $\hat{\theta}$, the difference between the summaries of a pair of corrections, the leave-one-plate-out jackknife recomputes $\hat{\theta}_{(-k)}$ without the pairs that touch plate $k$ and uses $\mathrm{se}^2_{\mathrm{jack}} = \frac{N_{\mathrm{pl}}-1}{N_{\mathrm{pl}}}\sum_k(\hat{\theta}_{(-k)} - \bar{\theta})^2$ over the $N_{\mathrm{pl}}$ plates ($\bar{\theta}$: their mean), with $t = \hat{\theta}/\mathrm{se}_{\mathrm{jack}}$ referred to a $t$ distribution with $N_{\mathrm{pl}} - 1$ degrees of freedom. A contrast is *resolved at the plate level* when its 95% jackknife interval excludes 0; when only its drug- or line-clustered interval does, it is resolved *by drug* or *by line* only. This test was fixed in a protocol revision written after the new-plate results had been read, so on Tahoe it is post hoc (the L1000 tests registered it; App. A.5). Because the plates are few, the test has little power for small differences, and we simulated the null of each design (App. J.2): the jackknife's false-rejection rate at the nominal level is 0.083–0.118 on the development plates with between-plate heterogeneity, so their $p$-values are optimistic, and 0.005–0.058 on the new plates. We report $p$-values calibrated against this null for the resolved new-plate contrasts against no correction, and Holm’s adjustment [Holm, 1979] where decisions are tested together.

**Evidence tiers.** From strongest to weakest: *confirmatory*, the single look at the sealed test rows; *pre-registered on fresh plates or a fresh compound*, frozen estimators on plates not used in development or for a compound held out of every fit; *pre-registered prospective*, predictions for new L1000 lines fixed from target-free diagnostics before any truth was built; *pre-registered on development data*; *pre-registered replication*, frozen before its data were read but after the Tahoe results were known (the L1000 A549 line); and *post hoc*, results found after seeing the data, which are leads for a later test. Every claim and its tier are listed in App. Table S10.

#### A.3 Tahoe plate pairs in full

This part gives every estimator, interval and paired test of the plate-pair comparison of Sec. 5.1, in the order of the main text.

**Identify-then-denoise beats no correction on new plates.** *As registered.* Chosen post hoc on the development pairs (0.776 [0.695, 0.867]; not the lowest there, and most lower ones are not in Fig. 2) and then frozen, identify-then-denoise met every registered decision on the new plates under the registered summary (pre-registered on fresh plates): 0.801 [0.772, 0.831], below no correction (F2), subtraction (F1) and the target-free scalar (F4, $-0.040$ [$-0.070$, $-0.010$]), and tied with the fitted scalar (F3; a tie was allowed). A secondary registered prediction, a larger gain over subtraction on the new plates than on the development pairs, was **not supported** (App. V). *At the plate level and under summed errors (post hoc).* Its gain over no correction is resolved at the plate level, also after Holm over F1–F4 (calibrated $p = 0.039$) and under the ratio of summed errors; its gain over subtraction is resolved by line only and, under the ratio of summed errors, sits in the MEK inhibitors. Under that summary both registered scalars, fitted (F3) and target-free (F4, $+0.074$), err less by line (the fitted scalar also at the plate level, $p = 0.036$, uncorrected), which their predictions excluded (App. K). **Caveat:** Adagrasib at 0.05 $\mu$M supplies 85% of the pairs and its rows on these plates had been used before, in a held-out-compound test; without it (an analysis of the registration) identify-then-denoise reaches 0.891 [0.835, 0.947], still below no correction ($-0.109$ [$-0.165$, $-0.053$]) but on few pairs of plates. On the development plates no contrast of identify-then-denoise is resolved at the plate level.

**Registered predictions not supported.** Other registered predictions on Tahoe, **not supported**: (i) a larger gain over subtraction on the new plates than on the development pairs; (ii) identify-then-denoise beats subtraction on the replicate plates: a tie; (iii) identify only gains little over subtraction on held-out Adagrasib: it gained more; (iv) per-component denoisers (each component denoised alone) tie identify-then-denoise: they did better, only through Adagrasib; (v) $\hat{\kappa} = \hat{\rho}_{\mathrm{tr}} \times$ a reliability from random halves of a unit’s DMSO cells: the product was larger in every fold (such halves count well-to-well noise as signal). In full: (i) above and App. V; (ii) replicate plates; (iii), (iv) held-out compound; (v) the noise is well-to-well (paragraphs below).

**Subtraction: the answer depends on the summary.** Under the registered summary, subtraction has a higher error than no correction on both pair sets (1.231 and 1.217; Fig. S5); under the ratio of summed errors it is lower by line on the new plates; neither direction is resolved at the plate level (Table S7). The excess under the registered summary comes from pairs with small true differences, and from the MEK inhibitors Binimetinib and Trametinib (subtraction’s relative error 2.799 and 1.790), whose truth may carry a drug-by-plate interaction (App. A.2). Prop. S1(iv) predicts the sign of the ratio of summed errors: with the new plates’ well-level reliability $\hat{R}_{\mathrm{well}} = 0.782$ and the development $\hat{\rho}$ between 0.719 ($\hat{\rho}_{\mathrm{2SLS}}$) and 0.822 ($\hat{\rho}_{\mathrm{tr}}$), $\hat{\rho}\hat{R}_{\mathrm{well}} > 1/2$ holds, as does the observed sign; on the development plates ($\hat{R}_{\mathrm{well}} = 0.683$–$0.694$) $\hat{\rho}\hat{R}_{\mathrm{well}}$ straddles $1/2$ and the condition does not decide.

**Replicate plates and well position.** Plate 14 repeats plate 6 well for well (checked for this test’s rows), so drug and position cancel in the difference of each drug dose and line. A separate pre-registered test of these differences, at every dose and with all fits on other plates, predicted that

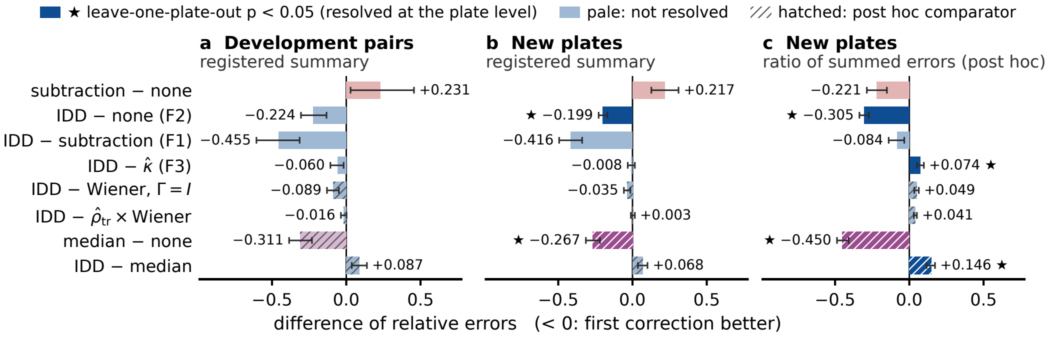


**Figure S4: Paired contrasts on Tahoe plate pairs**: difference in error between a pair of corrections ($< 0$: the first errs less), with 95% intervals resampling drugs (development) or lines (new plates); filled: resolved at the plate level. IDD: identify-then-denoise; F1–F3: registered new-plate decisions; $\hat{\kappa}$: fitted scalar (uses targets); median: other-drug median. $p$-values: App. Table S7.

identify-then-denoise beats subtraction there. On the replicate plates subtraction lowers the error to 0.763, and the prediction was **not supported** (a tie: $+0.020$ $[-0.080, +0.122]$); post hoc, under the ratio of summed errors, subtraction errs less. On the development pairs of these plates subtraction reaches 0.991 [0.827, 1.180], a gap not yet explained (App. K lists how the tests differ). On pairs at different wells, subtraction is far above no correction ($+0.820$ $[+0.341, +1.394]$), and a well-position correction lowers the error only before Holm correction (Holm interval $[-0.194, +0.005]$). That a shared position is what makes subtraction work stays a conjecture: most different-well pairs involve plate 13, whose DMSO wells sit elsewhere and whose reading is less reliable (App. J.4).

**Held-out compound and richer corrections.** With Adagrasib held out of every fit on all plates (pre-registered; the compound, not the plates, was fresh), identify only (the linear bridge, $\hat{\Gamma}$ applied to the reading's deviation) predicts each plate's deviation from the line's cross-plate mean better than subtraction; the registered prediction of little gain or a loss on most lines is not supported, in the bridge's favour (App. V). Of richer DMSO-based corrections, only per-component denoisers improved on identify-then-denoise on the new plates ($-0.023$ to $-0.019$), carried by Adagrasib (without it $+0.017$ to $+0.024$); fusion with fixed effects, a doubly robust correction and, on the development pairs, a neural bridge did not (Sec. Ext. 6.3). So the registered tie with identify-then-denoise was **not supported**; post hoc, a Gaussian per-component denoiser gains as much on the new plates as nonlinear ones (App. Table S10).

**The noise is well-to-well.** The pre-registered reliability from random halves of a unit's DMSO cells (0.878–0.883) predicted the fitted scalar as $\hat{\rho}_{\mathrm{tr}}\hat{R} =$ 0.705–0.732, above the cross-fitted $\hat{\kappa} =$ 0.512–0.618 in every fold: **the prediction was not supported**. Each half of a cell split holds cells of both wells, so whatever a well adds to all its cells counts as signal; using the unit's two wells as halves gives $\hat{R}_{\mathrm{well}} =$ 0.683–0.694, and the cell-level reading is **overturned**. We switched to the well-level estimate before the freeze; the shrink of Eq. (6) uses this well-level noise. Our rows average a capped number of cells; with all of a well's cells, the noise, and likely the gain, would be smaller (not tested).

**What the identification step adds (post hoc).** Under the registered summary identify-then-denoise ties the Wiener filter scaled by $\hat{\rho}_{\mathrm{tr}}$ on both pair sets, so what $\hat{\Gamma}$ adds to the shrunk reading is about one extra shrink factor; under the ratio of summed errors both Wiener filters, scaled or with $\Gamma = I$, err less on the new plates (by line; Table S7). The extra factor could reflect a transfer below full or a reliability overstated by a term that a unit's DMSO wells share but its drug wells lack; a post hoc bound does not separate them (App. J.3). Here identification is a test of how the plate reaches drug wells, not a source of plate-pair gain.

**The other-drug median errs least, against another reference (post hoc).** The median needs no transfer and carries no two-well noise; it has the lowest point error on both sets (0.733 on the new plates, the lowest of many columns compared post hoc), its gain over no correction on the new plates is resolved at the plate level, and its lead over identify-then-denoise is resolved at the plate level only

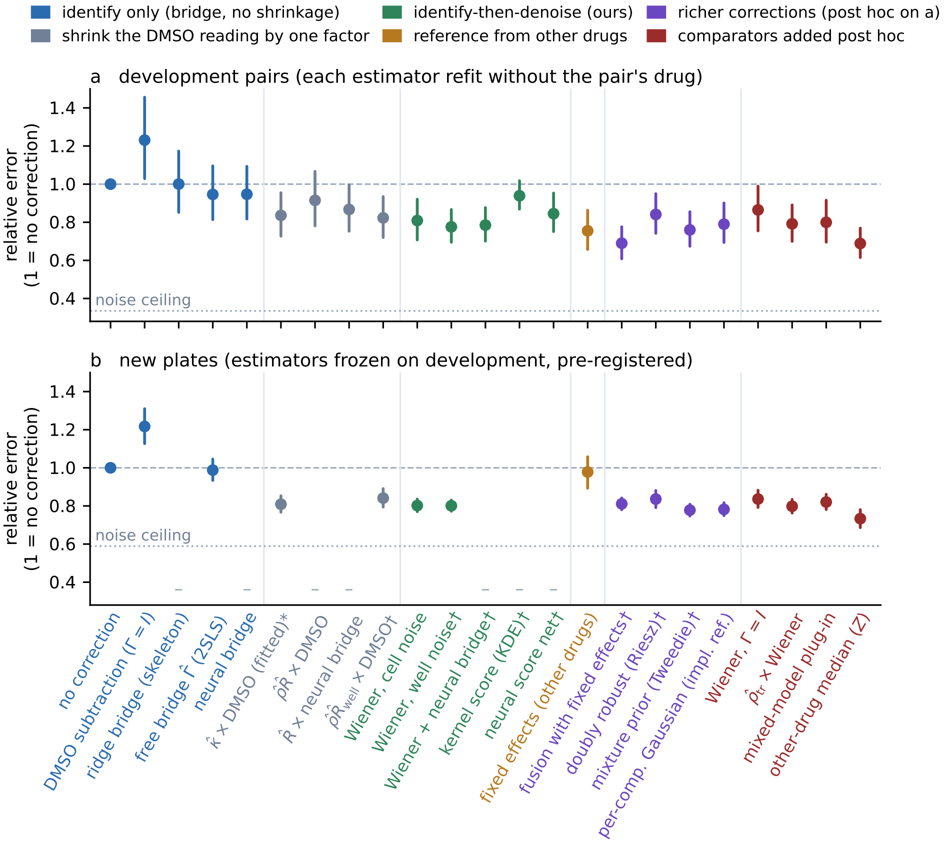


**Figure S5: Relative error of plate corrections on plate pairs**, $\|\hat{D} - D\|^2/\|D\|^2$ (1 = no correction, dashed; lower is better), under the registered summary $\overline{\mathrm{rel}}$. *Main reading:* subtraction (blue) errs more than no correction on both sets and identify-then-denoise (green, ours) less; on new plates (b) one fitted scale factor on the DMSO reading (grey, $\hat{\kappa}$) does about as well, and the post hoc other-drug median (red) errs least but measures effects against the plate's median drug. Points are means, bars 95% intervals, colours families of corrections. (a) 2,250 development pairs, each estimator refit without the pair's drug; intervals resample the 56 drugs. (b) Frozen estimators on 1,630 pairs of 8 new plates (pre-registered; 85% Adagrasib; –: not computed); intervals resample the 50 lines. *Wiener, well noise* is identify-then-denoise (post hoc in (a), pre-registered in (b)). Dotted: noise ceilings, the error a perfect correction keeps because the truth is noisy (cell-sampling noise only, so lower bounds). *Fitted to plate-pair targets of the other folds. †Development value post hoc. Bars are not paired tests: contrasts in Table S7, all values in App. Table S35.

under the ratio of summed errors, before adjustment for multiple comparisons. As a correction of one row it changes the estimand: $(Y_r - m_l) - Z_{u,-d} = \tau_{dl} - \nu_{u,-d} + \varepsilon_r$ measures the drug against the plate's median drug, not DMSO, which plate-pair truths cannot detect because they cancel whatever the two plates share.

#### A.4 The transfer and the instrument's leak in full

This part gives the tests of $\Gamma = I$ and the size of the instrument's drug signal behind Sec. 5.2.

**Transfer.** Clustered at the plate, the registered test (with little power and its size unverified at so few plates) does not reject $\Gamma = I$ on the development ($p = 0.146$) or the new plates ($p = 0.089$; values of $\rho$ in $\Gamma = \rho I$ not rejected: [0.585, 1.540] and [0.710, 1.165]). Post hoc, with the plate jackknife, we read single numbers that equal 1 under $\Gamma = I$ even if $\Gamma$ is not scalar: $\hat{\rho}_{\mathrm{2SLS}}$, the trace moment $\mathrm{tr}(\tilde{Z}^\top \tilde{Y})/\,\mathrm{tr}(\tilde{Z}^\top \tilde{W})$ with $\tilde{Y} = \tilde{S} + \tilde{W}$, and $\hat{\rho}_{\mathrm{tr}}$. $\hat{\rho}_{\mathrm{2SLS}}$ is below full transfer on the development plates (0.719 [0.568, 0.870], calibrated $p = 0.0092$). A similar point estimate recurs on the new plates (0.727 [0.501, 0.953], calibrated $p = 0.034$). After Holm's correction over the single-number

**Table S7: Paired contrasts on Tahoe plate pairs** (difference of errors; $< 0$: the first correction is better). (a) $\overline{\mathrm{rel}}$: registered mean of per-pair ratios; (b) RoS: ratio of summed errors (post hoc). Intervals: 95% intervals resampling drugs (development) or lines (new plates). $p$: leave-one-plate-out jackknife over the 6 development or 8 new plates (post hoc; development $p$-values are optimistic, App. A.2); in parentheses, calibrated against the simulated null of the same design (worst of the primary scenarios; App. J.2). F1–F4: registered new-plate decisions (App. V). IDD: identify-then-denoise; Wiener, $\Gamma = I$: *denoise only*; $\hat{\rho}_{\mathrm{tr}}\times$Wiener: denoise only times $\hat{\rho}_{\mathrm{tr}} = \mathrm{tr}\,\hat{\Gamma}/K$; $\hat{\kappa}$: fitted scalar (uses targets); $\hat{\rho}\hat{R}_{\mathrm{well}}$: target-free scalar on raw subtraction; median: other-drug median (post hoc). [§]Identify only, $\hat{\Gamma}\Delta w$ without the shrink, scored post hoc on the same pairs with the same folds and bridges (App. K).

| | development pairs | | new plates | |
|---|---|---|---|---|
| Contrast | $\hat{\theta}$ [interval] | $p$ (calibrated) | $\hat{\theta}$ [interval] | $p$ (calibrated) |
| *(a) registered summary* $\overline{\mathrm{rel}}$ | | | | |
| subtraction − none | $+0.231\ [+0.029, +0.456]$ | 0.823 (0.828) | $+0.217\ [+0.127, +0.310]$ | 0.494 (0.482) |
| IDD − none (F2) | $-0.224\ [-0.305, -0.133]$ | 0.644 (0.625) | $-0.199\ [-0.228, -0.169]$ | 0.0083 (0.0098) |
| IDD − subtraction (F1) | $-0.455\ [-0.605, -0.314]$ | 0.424 (0.393) | $-0.416\ [-0.494, -0.339]$ | 0.149 (0.149) |
| IDD − $\hat{\kappa}$ (F3) | $-0.060\ [-0.107, -0.018]$ | 0.725 (0.716) | $-0.008\ [-0.032, +0.016]$ | 0.898 (0.894) |
| IDD − $\hat{\rho}\hat{R}_{\mathrm{well}}$ (F4) | $-0.047\ [-0.087, -0.010]$ | 0.722 (0.706) | $-0.040\ [-0.070, -0.010]$ | 0.644 (0.631) |
| IDD − Wiener, $\Gamma = I$ | $-0.089\ [-0.130, -0.050]$ | 0.589 (0.561) | $-0.035\ [-0.058, -0.014]$ | 0.615 (0.605) |
| IDD − $\hat{\rho}_{\mathrm{tr}}\times$Wiener | $-0.016\ [-0.036, +0.002]$ | 0.852 (0.855) | $+0.003\ [-0.011, +0.016]$ | 0.931 (0.928) |
| IDD − identify only[§] | $-0.171\ [-0.236, -0.110]$ | 0.442 (0.402) | $-0.186\ [-0.226, -0.146]$ | 0.140 (0.138) |
| identify only − none[§] | $-0.054\ [-0.186, +0.096]$ | 0.938 (0.944) | $-0.012\ [-0.066, +0.046]$ | 0.941 (0.940) |
| median − none | $-0.311\ [-0.385, -0.231]$ | 0.284 (0.278) | $-0.267\ [-0.314, -0.219]$ | 0.041 (0.044) |
| IDD − median | $+0.087\ [+0.037, +0.139]$ | 0.676 (0.662) | $+0.068\ [+0.036, +0.101]$ | 0.311 (0.292) |
| *(b) ratio of summed errors RoS (post hoc)* | | | | |
| subtraction − none | $-0.117\ [-0.265, +0.061]$ | 0.835 (0.831) | $-0.221\ [-0.286, -0.151]$ | 0.144 (0.153) |
| IDD − none (F2) | $-0.249\ [-0.320, -0.180]$ | 0.431 (0.386) | $-0.305\ [-0.336, -0.272]$ | 0.0009 (0.0013) |
| IDD − subtraction (F1) | $-0.132\ [-0.275, -0.019]$ | 0.609 (0.562) | $-0.084\ [-0.139, -0.034]$ | 0.450 (0.445) |
| IDD − $\hat{\kappa}$ (F3) | $+0.004\ [-0.042, +0.044]$ | 0.966 (0.963) | $+0.074\ [+0.052, +0.098]$ | 0.036 (0.040) |
| IDD − $\hat{\rho}\hat{R}_{\mathrm{well}}$ (F4) | $+0.012\ [-0.030, +0.050]$ | 0.887 (0.882) | $+0.074\ [+0.049, +0.102]$ | 0.090 (0.094) |
| IDD − Wiener, $\Gamma = I$ | $-0.011\ [-0.049, +0.022]$ | 0.915 (0.913) | $+0.049\ [+0.033, +0.064]$ | 0.162 (0.172) |
| IDD − $\hat{\rho}_{\mathrm{tr}}\times$Wiener | $+0.007\ [-0.015, +0.026]$ | 0.920 (0.922) | $+0.041\ [+0.030, +0.051]$ | 0.062 (0.069) |
| IDD − identify only[§] | $-0.034\ [-0.094, +0.014]$ | 0.742 (0.712) | $-0.019\ [-0.054, +0.014]$ | 0.685 (0.682) |
| identify only − none[§] | $-0.215\ [-0.318, -0.104]$ | 0.602 (0.567) | $-0.285\ [-0.336, -0.230]$ | 0.017 (0.020) |
| median − none | $-0.336\ [-0.445, -0.234]$ | 0.380 (0.343) | $-0.450\ [-0.487, -0.408]$ | 0.0008 (0.0010) |
| IDD − median | $+0.087\ [+0.023, +0.154]$ | 0.217 (0.226) | $+0.146\ [+0.116, +0.173]$ | 0.038 (0.044) |

readings computed there, none designated in advance, its $p$ is 0.103; the trace moment and $\hat{\rho}_{\mathrm{tr}}$ are unresolved there. On the exploratory union of all 14 plates every scalar transfer, $\Gamma = I$ included, is rejected ($p = 0.0058$): the transfer is not scalar, or the other-drug effects in $Z$ depend on dose or drug class, a failure of (M2); the design cannot tell which. Plate 13, whose DMSO wells sit elsewhere, reads near full transfer, as an effect of the DMSO position predicts (descriptive; Sec. Ext. 3.1); such an effect scales every drug alike, so it does not predict the next reading. The least active decile of drugs reads closer to full transfer ($\hat{\rho}_{\mathrm{2SLS}} = 0.922$, set [0.445, 1.415], which also contains the all-drug estimate; descriptive), which leans toward a transfer, or other-drug effects in $Z$, that depend on drug activity.

##### Is the transfer full (moved from main Sec. 5.2)

| set | plates | $p,\ \Gamma = I$ | $\hat{\rho}_{\mathrm{2SLS}}$ [interval] |
|---|---|---|---|
| Tahoe, selection | 6 | 0.146 | 0.719 [0.568, 0.870] [a] |
| Tahoe, new plates | 8 | 0.089 | 0.727 [0.501, 0.953] [a] |
| L1000, A549 | 158 | 0.575 | 0.984 [0.920, 1.090] [b] |
| L1000, PC3 | 335 | 0.088 | 0.988 [0.977, 0.999] [c] |
| L1000, U2OS | 330 | $\leq$0.0001 | 0.989 [0.984, 0.994] [c] |
| L1000, MCF7 | 319 | 0.0003 | 0.988 [0.973, 1.004] [c] |

(S14)

We asked whether $\Gamma = I$, the assumption behind subtraction; the $p$ column is the registered test, $\hat{\rho}_{\mathrm{2SLS}}$ is post hoc on Tahoe (intervals: [a]plate jackknife; [b]$\rho$ not rejected by the test of $\Gamma = \rho I$; [c]jackknife over compound-plate batches). On Tahoe's few plates the transfer is undetermined: the test does not reject $\Gamma = I$, $\hat{\rho}_{\mathrm{2SLS}} < 1$ only on the selection plates (not on the new plates after Holm's adjustment, $p = 0.103$), and pooled over all 14 plates no scalar transfer fits ($p = 0.0058$, exploratory). On L1000's many plates $\hat{\rho}_{\mathrm{2SLS}}$ is near 1; $\Gamma = I$ is rejected on U2OS and MCF7, but this changes the error little (Sec. 5.3). So the gain of identify-then-denoise comes mainly from denoising (Sec. 5.1).

**How much drug signal leaks into the instrument (post hoc).** *Level.* Over the lines, the median ratio of the squared norm of a line's mean $\nu$ (the mean of $Z - w_u$ over its units, in which $c_u$ and $e_u$ average out under (A)) to that of its mean drug shift is $0.666$ on the development plates, at a median cosine of $0.863$ between them, and $0.914$ $[0.872, 0.957]$ at cosine $0.990$ on the new plates: the plate's median drug is far from inert. *Across-plate difference.* A plate pair sees only $\nu_a - \nu_b$; its squared size relative to the plate term is $0.035$ on the replicate plates, which carry the same library (one plate pair, no interval), $0.454$ $[-3.724, 4.633]$ on the other development pairs (uninformative) and $0.023$ $[-0.164, 0.211]$ on the new plates (unclipped plate-jackknife intervals, hence below 0). *Class-excluded instrument.* Rebuilding $Z$ from drugs of other mechanism classes moves $\hat{\rho}_{\mathrm{2SLS}}$ by $-0.02$ jackknife standard errors and the trace moment and $\hat{\rho}_{\mathrm{tr}}$ by $-0.009$ and $-0.014$; against a placebo that removes as many drugs at random this class-specific shift is detectable for the trace summaries ($p = 0.0099$), but every shift is far below one standard error (App. Table S42; detail: App. M and App. L). The check closes only the within-class part of $d \leftarrow p \rightarrow d' \rightarrow Z$, not associations through other strong drugs of a library. *DMSO placebo.* With one DMSO well of a unit as target and the other as reading, whose transfer is $I$ if both wells load the plate state equally, $\hat{\rho}_{\mathrm{2SLS}}$ is $0.752$ or $1.127$, depending on which well is the target, and equal loadings are not rejected on the development ($p = 0.321$) or new plates ($p = 0.584$; App. Table S41), a weak check at so few plates. It also cannot see a stronger uptake of the plate state, say at the plate edge, that a unit's neighbouring DMSO wells share but its drug wells lack; that would also pull $\hat{\rho}$ below 1 (Sec. Ext. 3.1). Both checks are weak at so few plates: the class check covers only same-class drugs in (M2), the placebo only the estimator, not (M2) or a position effect. Whether $\nu$ biases $\hat{\Gamma}$ stays open. *Reading.* The leak is large in level and small in the across-plate difference only on the replicate and new plates; it changes the estimand of the median correction and can bias $\hat{\Gamma}$ through (M2) beyond what the class-excluded check closes.

#### A.5 L1000 replication and prospective test in full

This part gives the L1000 contrasts of each line, the batch and multiplicity checks, and the prospective rule in full (Sec. 5.3).

**Replication (pre-registered replication).** After the Tahoe results were known, we froze an addendum for the plate-pair audit on L1000 [Subramanian et al., 2017], which measures landmark genes in bulk wells, before reading any of its expression values (App. O). On the A549 line (one profile per well, so a unit is a plate) at 24 h there are 111,843 pairs on 158 plates; estimators and settings are those of Tahoe. The profiles are already quantile-normalised per plate, so “no correction” is a normalised profile and the test concerns the plate difference this normalisation leaves. At 24 h 4 of the 9 registered claims replicate (Tahoe sign and plate-level interval excluding 0), 5 keep the Tahoe sign unresolved and 0 fail; at 6 h 8 replicate and 1 fails, as subtraction beats no correction under the registered summary. The jackknife treats plates as independent, but L1000 plates share processing batches: with compound-plate batches as clusters no verdict changes, but with bead batches as clusters, which leave the 24 h verdicts unchanged, only 5 of the 8 replicating 6 h claims remain. With a median of 19 DMSO wells per plate the reading is nearly noise-free, so shrinkage barely changes it, identify-then-denoise stays close to subtraction, and subtraction removes most of the plate difference (Table S8).

**Prospective test (pre-registered prospective).** We then asked whether target-free diagnostics choose the correction in advance: on the 3 further L1000 lines with the most plates (chosen from metadata) we computed the reliability, the plate-clustered test of $\Gamma = I$ and $\hat{\rho}_{\mathrm{2SLS}}$, and froze a regime and a prediction for each contrast before any truth was built. The rule puts each line in a regime. Subtraction suffices (regime S) where $\Gamma = I$ is not rejected and the reading is reliable. Identification is needed (I) where the reading is unreliable, or where $\Gamma = I$ is rejected and $\hat{\rho}_{\mathrm{2SLS}}$ is resolved below 1. Otherwise the regime is undetermined (U). Resolved below 1 means by its scalar set or, by an extension fixed before the diagnostics, by its leave-one-batch-out interval; the extension alone put U2OS in I. 10 of the 12 claims hold (Table S8). Every correction beats no correction on every line and removes most of the plate-pair error, and the sign condition of Prop. S1(iv) held, an

**Table S8: Plate-pair contrasts on L1000** (ratio of summed errors; $< 0$: the first correction is better). A549: pre-registered replication at 24 h, read leaving one plate out over 158 plates. Other lines: pre-registered prospective test, read leaving one compound-plate batch out; regime and prediction of identify-then-denoise (IDD) minus subtraction frozen before any truth was built (S: no difference; I: IDD better, resolved; U: no resolved loss of IDD). $R$: reliability of the DMSO reading (A549: the denoiser's trace ratio; other lines: split DMSO wells). $\Gamma = I$: plate-clustered test, its $p$ (at the resampling floor printed as a bound) and the 95% set of scalar transfers $\Gamma = \rho I$ (set empty: none is accepted), with $\hat{\rho}_{\mathrm{2SLS}}$ (A549: with that set; other lines: with the 95% leave-one-batch-out interval that the rule's extension reads). Median: other-drug median. –: not applicable; A549 is the replication line, and the regime rule was frozen for the prospective lines only.

| Line (h) | $R$ | $\Gamma = I$ | IDD − none | subtraction − none | median − none | IDD − subtraction | regime: outcome |
|---|---|---|---|---|---|---|---|
| A549 (24) | 0.993 | not rejected ($p = 0.575$, set [0.920, 1.090]); $\hat{\rho}_{\mathrm{2SLS}} = 0.984$ | −0.830 [−0.878, −0.782] | −0.798 [−0.892, −0.705] | −0.852 [−0.893, −0.812] | −0.032 [−0.096, +0.032] | – |
| PC3 (24) | 0.990 | not rejected ($p = 0.088$, set [0.980, 1.005]); $\hat{\rho}_{\mathrm{2SLS}} = 0.988$ [0.977, 0.999] | −0.839 [−0.870, −0.809] | −0.834 [−0.865, −0.803] | −0.851 [−0.877, −0.825] | −0.0052 [−0.0079, −0.0025] | S: miss |
| U2OS (6) | 0.991 | rejected ($p \leq 0.0001$), set empty; $\hat{\rho}_{\mathrm{2SLS}} = 0.989$ [0.984, 0.994] | −0.840 [−0.859, −0.820] | −0.841 [−0.860, −0.822] | −0.839 [−0.860, −0.819] | +0.0013 [−0.0002, +0.0029] | I: miss |
| MCF7 (24) | 0.993 | rejected ($p = 0.0003$), set empty; $\hat{\rho}_{\mathrm{2SLS}} = 0.988$ [0.973, 1.004] | −0.867 [−0.893, −0.841] | −0.863 [−0.890, −0.836] | −0.879 [−0.901, −0.856] | −0.0038 [−0.0064, −0.0011] | U: hit |

**Table S9: Development-validation rows, not the sealed test** (1,751 rows, 302 drugs; pre-registered on development data). These rows also served model selection (74 models in 159 scorings before the seal). Means over drugs with 95% drug-bootstrap intervals, which cover drug sampling, not retraining; last column: paired difference to the drug mean. *Rows.* Two-way additive: the reading $W_u$ plus a drug effect and a line effect, with no line-specific drug response. Linear skeleton (plate-level bridge): $s_r$ of Eq. (19) alone, that is drug and line effects plus the plate term $(\hat{\Gamma} - I)w_u$ of the 2SLS bridge pulled toward $I$ by a ridge (the plate-level bridge). Kronecker, full: kernel ridge regression of the plate-corrected shifts on the (drug, line) grid with the kernel $K_{\mathrm{drug}} \otimes K_{\mathrm{line}}$, plus the same plate term. [‡]Kronecker, drug part: that fit without its component common to all drugs (the line effect) and without the plate term, which $r_{\mathrm{line}}$ rewards, so its $r_{\mathrm{line}}$ is low by construction. Our model, no drug signature: our model without its measured drug-signature input. CPA, scGen and State (from scratch): published models trained on our training groups, State without a pretrained checkpoint. Source: imported score files[L] (App. X).

| | | full prediction | drug-specific component | |
|---|---|---|---|---|
| Model | Family | $r_{\mathrm{line}} \uparrow$ | $\mathrm{gap}_w \uparrow$ | $\Delta\mathrm{gap}_w$ vs drug mean |
| Drug mean | simple | 0.298 [0.286, 0.311] | 0.127 [0.116, 0.138] | (reference) |
| Two-way additive | simple | 0.378 [0.366, 0.390] | 0.091 [0.080, 0.103] | -0.036 [-0.041, -0.032] |
| Linear skeleton (plate-level bridge) | ours, linear | 0.378 [0.366, 0.389] | 0.091 [0.079, 0.103] | -0.037 [-0.041, -0.032] |
| Kronecker, full | ours, kernel | 0.385 [0.374, 0.398] | 0.093 [0.080, 0.105] | -0.034 [-0.039, -0.029] |
| Kronecker, drug part[‡] | ours, kernel | 0.298 [0.284, 0.312] | 0.148 [0.135, 0.160] | +0.020 [+0.017, +0.024] |
| CPA | published | 0.235 [0.220, 0.249] | 0.013 [0.008, 0.019] | -0.114 [-0.123, -0.105] |
| scGen | published | 0.284 [0.271, 0.297] | 0.153 [0.139, 0.166] | +0.025 [+0.020, +0.031] |
| State (from scratch) | published | 0.290 [0.274, 0.307] | 0.108 [0.091, 0.125] | -0.019 [-0.030, -0.009] |
| Our model, no drug signature | ours, neural | 0.399 [0.387, 0.411] | 0.118 [0.106, 0.131] | -0.009 [-0.013, -0.004] |
| **Our model** | ours, neural | 0.400 [0.389, 0.412] | 0.121 [0.108, 0.134] | -0.007 [-0.011, -0.002] |

easy prediction at these reliabilities. Both misses are identify-then-denoise against subtraction, the claims the rule exists for: on PC3 (regime S) the predicted tie is a resolved but negligible gain, and on U2OS (regime I; U and a hit without the extension) the predicted gain is absent. The rule is therefore not supported, and we withdraw the hypothesis that the test of $\Gamma = I$ and the reliability tell which correction a screen needs. The scalar plug-in of Prop. S1, a secondary reading fixed before any truth, put identify-then-denoise minus subtraction at $-0.0004$ to $-0.0003$; its values lie outside every observed interval, and scored as registered (a tie on every line) it holds 10 of the 12 claims, as many as the rule, missing on 2 of the 3 lines. Read post hoc as equivalence within $\pm$ the bound of App. A.1 (a convention: the bound limits gains only), from the frozen diagnostics divided by a target-free $\mathbb{E}\|D\|^2$ (0.0064 to 0.0085; a formula added after the truths), the interval of identify-then-denoise minus subtraction lies inside on U2OS and MCF7 but not on PC3.

#### A.6 The stochastic predictor in full

This part gives the predictor's model details, rows and metrics, scores for every model, the sealed-test contrasts, the unseen-drug results and side results behind Sec. 5.4.

**Model details.** In Eq. (19), $\hat{\Gamma}$ is Eq. (5) pulled toward $I$ by a ridge penalty. The start cells already carry the raw reading $w_u$, so the predicted plate term is $\hat{\Gamma} w_u$: unlike identify-then-denoise, the predictor applies the transfer to the raw reading. Swapping in the plate term of identify-then-denoise did not help (exploratory; App. V). App. P defines the distribution losses, maximum mean discrepancy and energy distance, and the further terms of the fit, among them a term that uses the instrument $Z$. Tahoe measures cells at a single time, so the path from control to treated cells is not identified [Weinreb et al., 2018].

**Prediction rows and metrics.** The predictor uses a response-blind split [Anonymous, 2026]: each (drug, line) group goes to training, validation or test by a hash fixed before any expression was read. The 1,751 validation rows (302 drugs) were used in development and model selection and then sealed on 2026-10-21, so we call them *development-validation rows*; the 1,747 test rows were kept out of development and scored once. The line-centred correlation $r_{\text{line}} = \text{corr}_g(\hat{Y}_r - m_l, Y_r - m_l)$ across genes scores the whole prediction and credits the plate term $\Gamma c_u$ as well as the drug effect. The drug-specific score $\text{gap}_w$ is the correlation $\text{corr}_g(\hat{Y}_r - W_u, Y_r - W_u)$ minus the mean correlation of the same predicted shift with the observed shifts of up to 20 other drugs on the same unit, so the plate largely cancels. Intervals are 95% drug-bootstrap intervals of paired differences (they resample drugs, not plates, so they may be too narrow, most for $r_{\text{line}}$, which credits the plate term); a difference is called higher or lower only when its interval excludes 0; otherwise we say the models tie, meaning no resolved difference, not a shown equivalence.

**Development-validation rows.** Our model has the highest $r_{\text{line}}$ point estimate of our comparison, level with its variant without the drug signature (Table S9; 0.400, against the drug mean $+0.102$ $[+0.097, +0.106]$), above CPA, scGen and State trained from scratch on our training groups (every contrast of a longer-trained three-seed version with them, logged by the one registered look after the seal, is in Table S61), but it trails the drug mean on $\text{gap}_w$ ($-0.0066$ $[-0.0111, -0.0022]$), as do all models of Table S9 except scGen and the drug part of the Kronecker model. The linear skeleton, the two-way additive model plus the transfer term, scores as the two-way additive model on both metrics (paired over the same rows, stored with the development-validation scores: $\text{gap}_w$ $-0.0005$ $[-0.0020, +0.0009]$, $r_{\text{line}}$ $-0.0005$ $[-0.0011, +0.0002]$). Post hoc, on an inner split of the training rows whose hold-out also chose checkpoints, the lead on $r_{\text{line}}$ holds for each of 5 training seeds, and no seed beats the drug mean on $\text{gap}_w$ (one falls below it; App. R).

**Sealed test (confirmatory).** Against the drug mean (the mean shift of the drug's training rows), our model has a higher $r_{\text{line}}$ ($+0.104$ $[+0.099, +0.109]$) but a lower $\text{gap}_w$ ($-0.0065$ $[-0.0116, -0.0012]$) on the test rows; these contrasts were computed post hoc from the logged scores of the single look. Most of the $r_{\text{line}}$ lead is already reached by the linear skeleton (our model minus skeleton $+0.024$ $[+0.021, +0.028]$). The registered candidate, a separable variant that splits the drift into a plate part and a plate-free drug part, lost the test: its $\text{gap}_w$ is below that of our model ($-0.0163$ $[-0.0191, -0.0137]$) and of the drug mean ($-0.0228$ $[-0.0282, -0.0177]$).

**Unseen drugs (development data).** For drugs held out in leave-drug-group-out folds, the drug effect is predicted from drug descriptors (structure, targets, reference signatures). A Kronecker kernel over drugs and lines scores above kernel ridge regression on $\text{gap}_w$ ($+0.0072$ $[+0.0046, +0.0101]$), and the separable variant of our SDE trained on top of it adds no clear gain ($+0.0018$ $[-0.0017, +0.0049]$). On the energy distance between predicted and observed cells (exploratory, post hoc over 4 training seeds), our SDE beats the control cloud shifted to the kernel-ridge mean in 4/4 seeds, mostly through the mean, but the static mean network and the single-step map with the same inputs only on the seed average ($-0.0099$ and $-0.0044$; in 2/4 and 1/4 seeds individually). It loses in 4/4 seeds to the same model with a drug-free offset of the unit in its skeleton, so the largest error left is not drug-specific, and permuting its drug embedding makes no clear difference (permuting all its drug inputs, the skeleton's included, raises the error): no drug-specific skill on new drugs beyond the kernel-ridge skeleton (Sec. Ext. 6.7; App. Table S58, where the single-step and offset comparisons are paired in every seed). On published benchmarks the SDE ties the perturbation mean on context transfer and falls below it on a few-shot cell-line transfer on the primary $\text{gap}_w$ (but beats it there on $r$, top-50 $r$, MSE and discrimination, point estimates), while the Kronecker model scores above it on context transfer and GEARS' unseen genes; run post hoc on their own benchmarks, CPA scores below it, and State, trained longer, beats it on $r$ and MSE but not on $\mathrm{gap}_w$, top-50 $r$ or discrimination (point estimates; App. S.2).

**Side results (post hoc).** On Tahoe, down-weighting units with noisy readings hurt the predictor (App. R). Noise terms learned with the drift, in place of the fixed $\sigma(1-t)$, did not improve on it on the Tahoe unseen-drug folds (learned factor nd minus the fixed noise, ED $+0.0033$ $[-0.0004, +0.0072]$, a tie; Table S73); on time-course data see App. T.1, T.2.

### B Evidence Map and Further Limitations

Which claims does the paper make, on what evidence, at which tier and with which limits? Table S10 lists each claim of the main paper and of Part I with its evidence, tier and result, grouped in the order of the main paper; App. B.1 adds the limitations that the main paper (Sec. 6) and Part I (Sec. Ext. 7) state only briefly. Where a row's wording differs from the main paper or App. A, those hold.

**Table S10: Evidence map.** Tiers (those of the main paper, Sec. 4, which groups the pre-registered kinds below into a single tier, App. A.2; and no others): *Confirmatory* (the one sealed-test look); *Pre-reg., fresh* (frozen, plates outside the development bench, or a compound held out of every fit); *Pre-reg. prospective* (predictions for new data fixed from target-free diagnostics before any of their truths was built); *Pre-reg., dev.* (registered, on data seen in development); *Pre-reg. replication* (frozen before its data were read, after the Tahoe results were known); *Post hoc* (exploratory). Tiers are listed from strongest to weakest. *Proof* marks a mathematical result, not an evidence tier. Result: point estimates only (95% intervals in the cited table or section); a bare number is a level (relative error or score), a number after ‘$-$’ is a paired difference. Plate pairs: relative error, lower is better. Model and variant names: App. Table S49 and Sec. Ext. 4 (*The Kronecker model*); V4 is our model without the drug signature, whose ablations Table S63 gives; the separable variant (V6) splits the drift into a plate part and a plate-free drug part; ESM is the protein language model view of the drug's targets (App. Table S26). Sources: as in the cited tables and sections, which mark their ledger imports[L].

| | Claim | Evidence | Tier | Result |
|---|---|---|---|---|
| *Theory* | | | | |
| 1 | Identification is not prediction: denoise the proxy, then apply $\Gamma$. | Prop. S1 | Proof | Wiener, kernel and neural denoisers estimate the same score (Eq. (S16)) |
| 2 | $\mathrm{gap}_w$ is a diluted mixture; Systema's reference keeps the plate. | Prop. S2 | Proof; pre-reg., dev. | unit-centred $+0.041$ |
| *Tahoe plate pairs (main paper, Sec. 5.1)* | | | | |
| 3 | Whether plain DMSO subtraction beats no correction is **not settled**: it errs more under the registered summary and less under the ratio of summed errors, and neither direction is resolved at the plate level. | plate pairs | Pre-reg., dev.; pre-reg., fresh; plate-level and ratio-of-sums readings post hoc | worse under the registered mean of per-pair ratios: 1.231 (dev.), 1.217 (new); better under the ratio of summed errors: subtraction $-$ none $-0.221$ by line (new); resolved at the plate level under neither (registered summary $p = 0.494$ new, 0.823 dev.; ratio of sums $p = 0.144$ new, 0.835 dev.); lowered the error on one same-well replicate plate pair (Table S3). Not evidence for this row: the plate-clustered test of $\Gamma = I$, which is inconclusive ($p = 0.146$ dev., 0.089 new) |
| 4 | Identify-then-denoise, target-free, beats no correction on 8 plates outside the bench (85% Adagrasib pairs, whose rows on these plates the held-out-compound test had used); its gain over subtraction holds by line only, and F3–F4 hold only under the registered summary. A secondary registered prediction, a larger gain over subtraction than on the development pairs, is **not supported**. | Table S35 | Pre-reg., fresh; plate-level and ratio-of-sums readings post hoc | 0.801; $-$ none $-0.199$ by line (plate level $p = 0.0083$; ratio of sums $-0.305$, $p = 0.0009$); $-$ fitted scalar $-0.008$ (ratio of sums $+0.074$: the scalar is lower); $-$ subtraction: lower by line only (plate level $p = 0.149$; ratio of sums $-0.084$, large only on the MEK inhibitors) |
| 5 | On the development pairs it was selected post hoc among the estimators compared there; it is not the lowest of them (fixed effects show no clear difference from it; fusion and the nonlinear per-component denoisers are lower). | Table S35 | Post hoc | 0.776; $-$ fitted scalar $-0.060$; $-$ fixed effects: no clear difference; fusion 0.690 |
| 6 | A bridge alone does not improve on no correction under the registered summary (under summed errors it does, post hoc; Table S37); one shrink factor does. **Overturned:** that this factor is the cell-level reliability (it is the well-level one). | Table S35 | Pre-reg., dev.; post hoc | bridge 0.947 (CI includes 1); scalar $-$ none $-0.164$; $\hat{\rho}\hat{R}$ $-$ scalar $+0.079$ |

*Table S10, continued*

| | Claim | Evidence | Tier | Result |
|---|---|---|---|---|
| 7 | Beyond shrinkage $\hat{\Gamma}$ adds one scale factor; the plate's other-drug median, and on the new plates the plug-in re-estimated on their other drugs, have a lower point error (by drug, development; by line, new plates) than identify-then-denoise. Qualifiers: under the registered summary no difference is resolved at the plate level. Under the ratio of summed errors every correction of Table S2 has a lower error than identify-then-denoise on the new plates, and there the median's lead is resolved at the plate level (uncorrected for multiplicity). The median measures the drug effect against the plate's median drug, $\tau - \nu$, not against DMSO. | Table S2 | Post hoc | dev., new: $-$ Wiener ($\Gamma = I$) $-0.089$, $-0.035$; $-$ $\hat{\rho}_{\mathrm{tr}} \times$Wiener $-0.016$, $+0.003$; $-$ median $+0.087$, $+0.068$; $-$ re-estimated plug-in (new) $+0.029$; none resolved by plate; ratio of sums (new): $+0.049$, $+0.041$, $+0.146$ (plate level $p = 0.038$) |
| 8 | On same-well replicate plates identify-then-denoise beats DMSO subtraction. **Not supported**; under the ratio of summed errors subtraction has the lower error. | Replicate plates 6/14 (new truth; plates used before) | Pre-reg., dev.; ratio-of-sums reading post hoc | $+0.020$ (Table S3); ratio of sums $+0.151$; no plate-level reading (two plates) |
| 9 | A well-position proxy lowers the error on different-well pairs. **Not supported** after Holm; read at the plate level, resolved after Holm under the ratio of summed errors only. | Different-well pairs (new truth; plates used before) | Pre-reg., dev.; plate-level and ratio-of-sums readings post hoc | $-0.088$; Holm-level $[-0.194, +0.005]$; ratio of sums $-0.108$; plate-level Holm $p$ 0.128 (registered summary), 0.0004 (ratio of sums) |
| 10 | A held-out compound: the bridge improves on DMSO subtraction. The registered decision (gain interval above 0) **holds**; the registered size prediction (little gain or a loss on most lines) is **not supported**, in the bridge's favour. | Adagrasib, all plates, 40 training lines | Pre-reg., fresh compound (not fresh plates) | error reduction $+0.164$ (seal-safe; App. V) |
| 11 | Nonlinear (Tweedie) denoisers match the Wiener filter. **Not supported** as registered (their error is lower, slightly); on the new plates a per-component Gaussian gives the same gain, on the development pairs it does not. | Table S35 | Pre-reg., fresh; post hoc | mixture $-$ Wiener $-0.023$; $-$ per-comp. Gaussian $-0.004$; dev. $-0.017$ to $-0.012$ |
| 12 | Fusion with fixed effects improves on the Wiener estimate. **Not supported.** | Table S35 | Post hoc; pre-reg., fresh | dev. $-0.086$; new $+0.010$, on the 237 fused pairs $+0.054$ |
| 13 | A doubly robust (Riesz) correction improves on the Wiener estimate. **Not supported** under the registered summary; under the ratio of summed errors its error is lower, slightly. | Table S35 | Pre-reg., fresh; ratio-of-sums and plate-level readings post hoc | $+0.034$; ratio of sums $-0.017$; neither resolved by plate |
| *Transfer and leak (main paper, Sec. 5.2)* | | | | |
| 14 | Whether drug wells move as far as DMSO wells ($\Gamma = I$) is **undetermined**: the plate-clustered test does not reject $\Gamma = I$ on either plate set; post hoc, the scalar estimate lies below 1 on the development plates and a similar value recurs, unresolved after Holm, on the new plates; pooled over all plates (exploratory), every scalar transfer is rejected. | Table S41 | Pre-reg., dev. and fresh (test of $\Gamma = I$ on each plate set); post hoc (one-restriction readings); exploratory (union) | $p = 0.146$ (dev.), $0.089$ (new); $\hat{\rho}_{\mathrm{2SLS}}$ $0.719$ (dev., calibrated $p = 0.0092$), $0.727$ (new, Holm $p = 0.103$); union $p = 0.0058$ |
| 15 | The instrument carries drug signal: the plate's median drug is far from inert, but its difference between the two plates of a pair nearly cancels on the replicate and new plates. | App. L.2 | Post hoc | level $0.666$ (dev.), $0.914$ (new); pair difference $0.035$ (replicate), $0.023$ (new) |
| 16 | The class channel of (M2) is small: rebuilding the instrument without the row's class moves the transfer estimate by far less than one standard error (only a large class effect would reach one standard error at 6 plates), although a small class-specific shift is detectable against a random-removal placebo. | class-excluded instrument (App. M) | Post hoc (requested in review) | $\hat{\rho}_{\mathrm{2SLS}}$ 0.719 to 0.718, shift $-0.02$ jackknife standard errors; L1000 $-0.03$; shifts of the trace moment $-0.009$ and of $\hat{\rho}_{\mathrm{tr}}$ $-0.014$ (placebo $p = 0.0099$) |
| *L1000 (main paper, Sec. 5.3)* | | | | |
| 17 | Second screen, registered verdicts at 24 h: 4 of 9 claims replicate, 5 have the Tahoe sign but are unresolved, 0 fail (at 6 h: 8, 0, 1). The replicating claims are the corrections against no correction under the ratio of summed errors and the median against none under the registered summary. Post hoc reading: subtraction removes most of the plate difference; subtraction has the Tahoe signs only in the 24 h slice, where its mean-of-ratios estimate is unresolved; $\Gamma = I$ not rejected at 24 h (rejected at 6 h, with an empty scalar set); reliability near 1. | L1000 A549, 158 plates (24 h primary, 6 h secondary; Table S4) | Pre-reg. replication | plate level, 24 h: median $-$ none $-0.450$ ($p < 10^{-6}$), ratio of sums $-0.852$ ($p < 10^{-6}$); identify-then-denoise $-$ none $-0.830$ (ratio of sums; registered summary $p = 0.475$); subtraction $-$ none $-0.798$ (ratio of sums; registered summary $+0.793$, $p = 0.525$); identify-then-denoise $-$ subtraction $p = 0.322$; $\Gamma = I$ $p = 0.575$, $\hat{\rho}_{\mathrm{2SLS}} = 0.984$; reliability 0.993; plates nested in 64 batches; leave-one-batch-out (post hoc) changes no verdict; with bead batches 5 of the 8 replicating 6 h claims remain |

*Table S10, continued*

| | Claim | Evidence | Tier | Result |
|---|---|---|---|---|
| 18 | Prospective test on 3 further L1000 lines (PC3, U2OS, MCF7), chosen from metadata: every plate-level correction beats no correction on every line. **Not supported:** the regime rule that used the test of $\Gamma = I$ and the reliability to choose between identify-then-denoise and subtraction. The plug-in of Prop. S1 (secondary, recorded before the truths) put their difference near zero, an easy prediction at reliability and transfer near 1, but its values lie outside every observed interval; scored as regime S on every line, it holds 10 of 12 claims, as many as the rule, and misses on 2 of 3 lines. | L1000, Table S5 | Pre-reg. prospective | 10 of 12 claims hold (ratio of sums, leave one batch out); identify-then-denoise $-$ subtraction $-0.0052$ $[-0.0079, -0.0025]$, $+0.0013$ $[-0.0002, +0.0029]$, $-0.0038$ $[-0.0064, -0.0011]$ |
| *Predictor (main paper, Sec. 5.4)* | | | | |
| 19 | Our model has the highest $r_{\text{line}}$ point estimate among the full predictors of the main comparison, level with its variant without the drug signature (the ablation of V4 without the kernel moment ties), but trails the drug mean on $\text{gap}_w$ ($-0.0066$ $[-0.0111, -0.0022]$); its boundary losses carry the neural part. | validation rows; ablation | Pre-reg., dev. | $r_{\text{line}}$ $-$ drug mean $+0.102$; ablation of V4 without the boundary losses: $r_{\text{line}}$ 0.377, $\text{gap}_w$ 0.090, the skeleton's own values (V4 with them: 0.399, 0.118; Table S63) |
| 20 | In the one registered look at the development-validation rows after the seal, the longer-trained three-seed version of our model (the ensemble) leads CPA, scGen and State on $r_{\text{line}}$ and CPA and State on $\text{gap}_w$, but trails scGen on $\text{gap}_w$. | validation rows, look after the seal (Table S61) | Pre-reg., dev. | ensemble $-$ scGen, CPA, State: $r_{\text{line}}$ $+0.125$, $+0.175$, $+0.118$; $\text{gap}_w$ $-0.029$, $+0.115$, $+0.021$ |
| 21 | On the sealed test our model has a higher $r_{\text{line}}$ and a lower $\text{gap}_w$ than the drug mean. | sealed test, logged scores | Post hoc (from the confirmatory look) | $r_{\text{line}}$ $+0.104$ $[+0.099, +0.109]$; $\text{gap}_w$ $-0.0065$ $[-0.0116, -0.0012]$ |
| 22 | **Not supported:** the separable variant matches or exceeds our model and the drug mean. | sealed test | Confirmatory | $\text{gap}_w$: separable variant $-$ our model $-0.0163$; $-$ drug mean $-0.0228$ (App. Table S59) |
| 23 | Longer training and a contrastive loss exceed the drug mean on $\text{gap}_w$. | inner split | Post hoc | longer training $-$ our model $+0.0072$; $+$contrastive $-$ drug mean $+0.0052$ |
| 24 | On the inner split (whose hold-out also chose the checkpoints) the predictor's lead over the drug mean on $r_{\text{line}}$ and over the linear skeleton holds for every training seed; on $\text{gap}_w$ against the drug mean the seeds tie, except one that is lower. | inner split, 5 seeds (App. R) | Post hoc | ensemble $-$ drug mean: $r_{\text{line}}$ +0.106, $\text{gap}_w$ $-0.001$, $\text{gap}_w(\hat{\delta})$ $+0.047$; ensemble $-$ skeleton $\text{gap}_w$ +0.033; lowest single seed $-$ drug mean $\text{gap}_w$ $-0.006$ $[-0.010, -0.001]$ |
| 25 | The denoised plate correction improves the predictor. **Not supported.** | inner split | Post hoc | $r_{\text{line}}$ $-0.0007$; $\text{gap}_w$ $+0.0001$ (CI includes 0) |
| 26 | Unseen drugs: the Kronecker skeleton carries the gain; a protein language model adds nothing beyond the targets (stacked with them it scores slightly lower). | unseen-drug folds | Pre-reg., dev.; post hoc (Addendum I.3, written after the test look) | Kronecker $-$ kernel ridge $+0.0072$; separable SDE (V6) on the Kronecker skeleton $-$ Kronecker $+0.0018$; ESM $+$ targets $-$ targets $-0.0030$ (lower) |
| 27 | Unseen drugs, cell distributions: the dynamics model's simulated cells are closer to the observed cells (energy distance) than the shifted control cloud in every training seed, mostly through a better mean, and than same-input maps without dynamics on the seed average, not in every seed; a drug-free offset of the unit beats the model, and permuting the drug embedding makes no clear difference. | unseen-drug folds, training rows of the held-out drugs (Sec. Ext. 6.7) | Post hoc | energy distance, SDE $-$ static network $-0.0099$, $-$ single-step map $-0.0044$ (seed average; interval below 0 in 2/4 and 1/4 seeds; paired within each seed); loses to the unit offset (4/4, paired within each seed); Fig. S3, Table S58 |
| 28 | With an Ornstein–Uhlenbeck reference in place of the annealed Brownian one, the SDE beats neither the static network nor the single-step map at any noise scale; the main model keeps its annealed noise. | unseen-drug folds, noise grid (App. T) | Post hoc | no $\kappa^2$ of the grid, the out-of-fold choice included (values in Table S70) |
| 29 | On published benchmarks the SDE ties the perturbation mean on context transfer, trails it on a few-shot cell-line transfer on the primary $\text{gap}_w$ (but is above it there on $r$, top-50 $r$, MSE and discrimination, point estimates) and on GEARS' sets scores as its Kronecker skeleton, above it; the Kronecker model scores above it on context transfer and on GEARS' unseen genes; run post hoc on their own benchmarks, CPA scores below it, and State scores below it on $\text{gap}_w$, top-50 $r$ and discrimination but, trained longer, beats it on $r$ and MSE (point estimates). | W1–W3 (Tables S66–S68) | Pre-reg. (decisions of Table S64); post hoc (CPA, State) | levels; W1 Kang $r$: SDE 0.866, perturbation mean 0.872, Kronecker 0.953, CPA 0.826; W2 $\text{gap}_w$: SDE 0.197, perturbation mean 0.212, State 0.093 (longer run 0.144); W2 $r$: perturbation mean 0.346, State's longer run 0.395 |
| *Audit* | | | | |
| 30 | Audits caught leaks: salt twins across the splits; validation rows among the Kronecker choice's $\text{gap}_w$ references. | Table S76 | Post hoc | 146 twin test rows left out of the primary analysis; Kronecker choice without them: unchanged |

#### B.1 Further limitations: design, neural runs and leakage audits

The general limitations (one screen, few plates, one transfer for all drugs, traceability is not correctness, a procedural seal) are stated in the main paper (Sec. 6, Limitations) and in Part I (Sec. Ext. 7); this subsection adds the design, neural-run and leakage details.

**Limitations.** (i) *Selection*: identify-then-denoise was chosen post hoc among the estimators we compared; its fresh-plate test is pre-registered, but 85% of those pairs are Adagrasib, a compound used before on those plates, and the pairs of the other drugs lie on 4 plate pairs. (ii) *Design*: plate-pair intervals condition on the plate design (the development pairs come from 5 plate pairs, and 74% of the pairs lie on plates 6 and 14, whose replicate units were checked to sit at the same wells, so that these pairs share wells is our inference; Sec. Ext. 6.2) and treat the estimated covariances and bridges as fixed. (iii) *Neural runs*: registered decisions are seed-1 decisions (three-seed means repeat them); the separable variant ran with width 256, narrower than registered; inner-split checkpoints are picked on the scored rows. (iv) *Scope*: the denoiser does not yet help any predictor; fusion and doubly robust corrections would need calibrated variances that we do not have; the SDE is a transport map whose drift is not identified. (v) *Leakage audits* (post hoc): some validation and test rows have a same-line salt twin in training; such rows are excluded from the primary analysis of each sealed look (146 test rows; App. Table S14); the $\text{gap}_w$ reference drew validation rows during hyper-parameter choice; without them the Kronecker choice is unchanged (old-reference scores reproduced exactly).

### C Data Sets, Splits and Models, Step by Step

Which rows does each result rest on, and could any fitted quantity have seen a held-out response? This appendix answers both for the data behind the main paper’s Secs. 3–5; the L1000 rows, units and counts are in App. O. It lists every data set behind the paper, the data sets of the comparison models and the time courses of the repository, and for each of them the steps from the raw data to the rows that are trained or scored. Table S11 is the overview; a step table per data set follows; the model tables at the end say, for every model, what it is trained on, what it is evaluated on, what it reads and where it is reported.

**How to read the step tables.** Steps are numbered in order, from the raw data to the scored rows. *Count* prints a value that the release build reads from a stored result or configuration file, as everywhere in the paper. Where no stored file feeds the build, the cell names, by its role, the record that holds the count (“in …”; artefact map, App. X); “not recorded” marks a count that no file holds; a dash marks a step without a count. Sealed sets are described by rule, seed and defining file; their members are never listed, and the files that hold sealed names are never opened. A seed quoted as code (`default_rng(`$s$`)`) is the `numpy` generator of that step. Units: a *row* is the mean profile of a line in a well, a *unit* $u$ is plate $\times$ line, $W_u$ is the unit’s training DMSO mean and $B_l$ (the $m_l$ of Table S48) the line’s training DMSO mean.

#### C.1 Tahoe: the group split, the development bench and the sealed looks

The group split is applied to every Tahoe cell before any bench is built (Table S12). The development bench (Table S13) is the common bench of every compared model; its validation rows were used in development and then looked at once, and the test groups, which no development bench holds, were looked at once on a separate test bench (Table S14).

**Table S11: Overview of the data sets**: role, models, where reported and sealed parts. Step tables: Tables S12–S25; prior knowledge: Tables S26 and S27; models: Tables S28–S31. Variant codes (V5: our model; V6: the separable variant; V6$^*$: its registered shallow version; R7: our model trained longer) and every other code of models, corrections, scores and protocols are keyed in App. P.1 (Tables S49–S53).

| Data set | Role in the paper | Models that use it | Reported in | Sealed parts |
|---|---|---|---|---|
| Tahoe-100M group split [Zhang et al., 2025, Anonymous, 2026] | upstream of every Tahoe bench: training, validation and test (drug, line) groups; frozen held-out drugs and test samples of an earlier project removed | none (a split, no fit) | Sec. Ext. 5; Fig. S6(a); App. D | validation and test groups; frozen held-out drugs and test samples |
| Development bench (plates 3, 6, 9, 12, 13 and 14 at 5 $\mu$M) | common bench of the simple, published and our models (validation rows of Table S6); base of the inner split, plate pairs and unseen-drug folds | drug mean, two-way, line-embedding ridge, linear bridge, Kronecker, CPA, scGen, State, our model | Tables S6, S62, S63; Fig. S10 | validation rows (used in development, sealed on 2026-10-21); test groups not in this bench |
| Sealed looks (validation; test bench) | the validation look (pre-reg., dev.) and the confirmatory test look | validation: R7 ensemble and ensemble blend, V5, CPA, scGen, State, drug mean; Part B: identify-then-denoise, neural bridge, fitted scalar. Test: V5, V6$^*$, drug mean, linear and NPS skeletons, Kronecker (full and drug part) | Tables S60, S59, S15; Sec. Ext. 6.5 | each spent once |
| Inner split | model selection and development scores on training rows | V5, V5c, V5k, V6 family, drug mean, skeleton, Kronecker | App. R; Tables S56, S59 | none (training rows) |
| Development plate pairs | a truth of the plate difference that needs no model of the correction (development) | plate-correction estimators | main Fig. 2(c); App. A.3; Fig. S2; Table S35; Fig. S7 | none (training rows) |
| All-plates extract: new plates, held-out compound | pre-registered new-plate test (E1.f and follow-ups); held-out compound H3$'$ | frozen plate-correction estimators; H3$'$ bridges | Table S35; App. V | validation and test cells dropped before any expression is read |
| All-plates training bench (`tahoe14`) | replicate plates (B1.1), different positions (B1.10), causal-graph checks (T9) | subtraction, identify-then-denoise, ComBat, RUV-III (our port), position proxy | Table S3; App. J.4, N | sealed groups never stored with expression |
| Unseen-drug folds | leave-drug-group-out test of the drug models and of the dynamics model | drug regressions, Kronecker posterior, V5k, V6, dynamics model and comparators | Sec. Ext. 6.6; App. S.2; Figs. S3, S9; App. T (Tables S70, S71); App. R, T.3 | none (held-out drugs’ training rows) |
| L1000 A549 and the prospective lines [Subramanian et al., 2017] | second screen: plate-pair replication (pre-registered replication) and prospective test (pre-registered prospective) | no correction, subtraction, identify-then-denoise, other-drug median | main Sec. 5.3; Tables S4, S5; App. O (design, rows, units and counts) | none (public data; each addendum frozen before its truths were built) |
| MIX-Seq trametinib time course [McFarland et al., 2020] | a held-out-time protocol of the predictor SDE (P-MX; repository only); the dynamics model of Fig. S3 is trained on Tahoe | predictor SDE (P-MX) and training-free baselines | Fig. S6(a,e): data and split; P-MX results only in the exploratory noise comparison of App. T.1 | none (public data); the held-out time is a test target only |
| sci-fate A549 dexamethasone (labelled RNA) [Cao et al., 2020] | value of the noise term $G$ on time data with observed transitions (exploratory, post hoc) | transition model with noise arms sf-F1, sf-G1, sf-G2, sf-G1b (and sf-F2, sf-G0b, sf-G2b) | App. T.2; Tables S74, S22(f) | none (public data); the 6 h and 10 h times held out |
| W1: scGen and CPA sets [Kang et al., 2018, Haber et al., 2017, Hagai et al., 2018] | context transfer on the published files and splits | perturbation mean, Kronecker, V5-ext, scGen; CPA (post hoc, descriptive) | Tables S66, S64 | each set’s test fold, scored once per model |
| W2: Replogle–Nadig [Replogle et al., 2022] | few-shot cell-line transfer on State’s files and folds | context and perturbation means, two-way, Kronecker, V5-ext; State (post hoc, descriptive) | Tables S67, S64 | State’s test perturbations, scored once per model |
| W3: GEARS sets [Norman et al., 2019, Adamson et al., 2016, Dixit et al., 2016, Replogle et al., 2022] | unseen single genes and Norman pairs on GEARS’ simulation split [Roohani et al., 2024] | perturbation mean, additive, linear, Kronecker, V5-ext | Tables S68, S64 | GEARS test keys, scored once |
| Prior knowledge | drug and line features of the models | Kronecker, drug regressions, our models’ drug embedding, drug views, line context | App. P, V; Fig. S9 | none; leakage guards in Tables S26, S27 |
| Other time courses | in the repository only (MIX-Seq leave-lines-out and cross-drug, sci-Plex3, sci-fate random-halves kinetics, NCI TPW [Monks et al., 2018]) | linear transfer models, P-MX | no result in this paper (Table S22), except the MIX-Seq leave-lines-out noise comparison of App. T.1 (the sci-fate value-of-$G$ check has its own row above) | none |

**Table S12: Tahoe-100M: the group split and the sealed sets, step by step** (applied to all of Tahoe before any bench is built). Salt forms: the group split and the replicate part of the frozen test are keyed by the drug string, the frozen held-out drugs by desalted connectivity group; salt forms of a compound can still fall on both sides (audit of 2026-10-21, salt twins: split record); every fold built later is keyed by the base name, and both sealed looks drop same-line salt twins (Table S14).

| Step | What is done | Output | Count |
| --- | --- | --- | --- |
| 1 | Read only the condition labels (drug, line, dose) of every Tahoe condition: no expression, response or model output. Unit: the (drug, line) group; every dose of a group stays on the same side. | condition and group list | not printed: the group counts are held only by the access-restricted split manifest, which the build does not read |
| 2 | Response-blind group split [Anonymous, 2026]: within each drug, its lines are ordered by an MD5 hash of drug and line (`2061` is the hash key, not a generator seed); with $f$ = `test_fraction` = `validation_fraction` = `0.10`, the first $\max(1, \mathrm{round}(fn))$ of its $n$ lines go to test, the next as many to validation and the rest to training; drugs with $n < 3$ lines stay in training. | `groups.csv` (sealed, read-only) | not printed (as in the first step; the split record transcribes them) |
| 3 | Label every cell by its drug and line key; DMSO cells are always training; keys that are not found are *unmatched*. | cell labels | — |
| 4 | Frozen held-out drugs (earlier project): structural-analogue groups (desalted connectivity blocks); a fifth of the groups drawn without replacement (`default_rng(20261004)`), written once and reused. | `heldout_split.json` (sealed, never opened) | held drug keys: 71 (frozen-split guard of the inner-split runs) |
| 5 | Frozen test samples (earlier project; unit: well): every sample of the frozen held-out drugs (previous step), plus the last plate of the first third of the drugs replicated on $\geq 2$ plates (seed `20261016`). Its validation part is not used here. | frozen test samples | cells removed from the development-bench plates: 311,203 |
| 6 | Remove both frozen sets before any bench is built: labelled *excluded* and dropped in the development bench, dropped in the all-plates training bench, never extracted into the all-plates extract. Development-bench runs that load through `load_prepared`, `inner_dilution` or `ood_scores` assert that no row’s drug string equals a held group key (exact match); salt twins of held drugs among the training rows are counted, not asserted. The `tahoe14`, all-plates and predictor runs rely on the build-time drop. The 2026-10-21 audit found held drugs whose other salt form is in training (split record, salt twins). | benches of training groups (and, in the development bench, validation groups) | among the inner-split runs’ training rows: exact matches 0, base-name twins 0 (frozen-split guard); held drugs with another salt form in training: salt-twin audit of the split record |
| 7 | Seal: validation rows used in development until 2026-10-21, then sealed and looked at once (pre-registered); test groups looked at once (Addendum T). | sealed validation and test sets (Table S14) | scored validation rows 1,751; scorable test rows 1,747 |

**Table S13: Development bench, step by step** (the comparison bench of Table S6; base of Tables S16, S17 and S18). Caveats: the rows of Table S6 are validation rows used during design, not a held-out test; CPA's early stopping and State's checkpoint choice read validation cells (the published-model step); the Kronecker hyper-parameter choice drew $\text{gap}_w$ references from validation rows (App. B.1).

| Step | What is done | Output | Count |
| --- | --- | --- | --- |
| 1 | Extract (the `lis_measured` cells): the plates with $5\,\mu$M wells (plates 3, 6, 9, 12, 13 and 14), every $5\,\mu$M well and every DMSO well, all lines, at most `CAP=50` cells per (well, line). Genes: the 2,000 highly variable genes (HVG), chosen once on the DMSO cells of these plates by the dispersion of $\log(1 + 10^4 x / \sum x)$, with the total over all genes, among genes detected in at least `2%` of DMSO cells; no treated cell enters the choice. Each cell is then normalised by its total over these genes (the *Rows* step). | `Xh.npz`, `obs.parquet` | plates 6; genes 2,000 |
| 2 | Label every cell with the group split; DMSO is training; the frozen test samples are *excluded*. | per-cell label | training 730,116, validation 87,445, test 86,992, excluded 311,203 (App. D) |
| 3 | Keep training and validation cells; the test groups and the frozen test are never read in. | `bench/cells.parquet` | 817,561 cells |
| 4 | Rows: mean of $\log(1 + 10^4 x / \sum_{\text{HVG}} x)$ over the cells of a (well, line); units $u$ = plate $\times$ line with $W_u$; $B_l$ per line. | `rows.parquet`, `means.npz` ($Y, W, B$) | units 300; rows: training 15,040 (each found again in the all-plates training bench, whose build record counts them), validation 1,805 |
| 5 | Fit rows of the simple and linear models (`bench_export.py`): training drug rows with $\geq 10$ cells and a training DMSO in the unit; the line-embedding ridge picks its $\lambda$ on a random tenth of them. The neural models use the inner fit rows (Table S16); the Kronecker model uses training (drug, line) cells; the published models use cells (the published-model step below). | fit rows | 14,334 rows (the candidates of the inner split, same rule) |
| 6 | Scored validation rows: validation, non-DMSO, with $W_u$ and $n \geq 20$ cells. | predictions and score files of every model | 1,751 rows, 302 drugs |
| 7 | Published models, official code, trained on the bench training cells: CPA with line and plate covariates, its validation loss (early stopping) on the validation cells; scGen on training cells only, early stopping on scvi's internal hold-out of training cells, latent shift with same-plate pairing; State from scratch with plate as batch, the validation groups listed as its few-shot validation and test sets (held out of its training; their validation loss picks `best.ckpt`), each unit's DMSO cells as control pool. | `bench/preds/` (CPA, scGen, State) | — |
| 8 | Loader guard: the runs of the released code (`itd`) on this bench set the targets of every non-training row to missing before any fit or score (`blank_nontrain`); the runs built on `load_prepared`, `inner_dilution` and `ood_scores` also assert that no row's drug string is a frozen held group key; the predictor runs rely on the bench build, which never read the frozen test in. | training targets only | — |
| 9 | Seal on 2026-10-21: every earlier validation score (Table S6) is a development number; afterwards a single pre-registered look (Table S14). | sealed validation rows | 1,751 rows |

**Table S14: The sealed looks, step by step**: the pre-registered look at the sealed validation rows (Addendum VC; Table S60) and the confirmatory look at the test groups (Addendum T; Table S59). Models of the test look: V5, V6$^*$, the drug mean, the linear and neural-bridge (NPS) skeletons and the Kronecker model (full and drug part); CPA, scGen and State were not registered for the test look (Addendum T); scoring them now would be a second look at the sealed test groups, so they have validation-look scores only (Table S60). Absolute test-look scores of every model: Table S15. Caveats of the validation look: its rows were used in design before the seal, and its plate pairs share plates with the development pairs.

| Step | What is done | Output | Count |
|---|---|---|---|
| *(a) Validation look (pre-registered on development data)* | | | |
| 1 | Start from the scored validation rows of the development bench (non-DMSO, $W_u$, $n \geq 20$). | eligible rows | 1,751 rows |
| 2 | Primary analysis: drop the rows with a same-line salt twin in training. | primary rows | 1,601 rows, 294 drugs; twin rows 150 (32 drugs) |
| 3 | Part B: validation plate pairs (the same drug and line on a pair of plates). | validation plate pairs | 280 pairs, 56 drugs |
| 4 | Models frozen before the look (R7 seeds 1–3; blend weight $w = 0.700$); one look, logged; paired drug bootstrap. | `vc_scores.json` (Table S60) | — |
| *(b) Test look (Addendum T, confirmatory)* | | | |
| 1 | Test bench: the development bench unchanged, plus the test-group rows of the same plates at $5\,\mu$M with split *test*; $W$ and $B$ come from training DMSO, so they do not change. | `bench_test/`, sealed target hash | test cells 86,992 |
| 2 | Scorable test rows: non-DMSO, $W_u$, $n \geq 20$ (the validation rule). | scorable test rows | 1,747 rows |
| 3 | Before the look: V6$^*$, the shallow variant, chosen mechanically on the inner hold-out, with gate checks of file hashes, steps and the inner split. | selection file | inner split: 12,893 fit, 1,417 hold rows |
| 4 | One look: logged open, scoring, logged done; validation targets set to missing on loading; references $\mathcal{O}(r)$ from training and test rows. | `test_scores.json` (Table S59) | — |
| 5 | Primary analysis drops the test rows with a same-line salt twin; secondary keeps every scorable row; T.post (post hoc) reuses the logged per-row scores (no target re-read) to compare our model with the drug mean and the other references (main paper, Sec. 5.4). | primary and secondary analyses | twin rows 146; secondary 1,747; primary rows and drugs in the header of Table S59 |

**Table S15: Every model scored at the one test look: absolute scores** (Addendum T, primary analysis: 1,601 rows of 296 drugs, salt twins excluded; means over drugs with 95% drug-bootstrap intervals). The values are the logged summary of the look (ledger import$^{\mathsf{L}}$, sha256-checked); nothing was re-scored and no per-row file was read. The registered contrasts and the post hoc contrasts of T.post are in Table S59 and App. V; this table adds the levels, among them those of the neural-bridge (NPS) skeleton and the full Kronecker model (descriptive; no decision rests on them). Models: App. P.1.

| Model (test look, primary analysis) | $\mathrm{gap}_w \uparrow$ | $r_{\mathrm{line}} \uparrow$ | MSE$\downarrow$ |
|---|---|---|---|
| Our model (V5) | 0.1208 [0.1072, 0.1345] | 0.400 [0.389, 0.413] | 0.0297 [0.0286, 0.0311] |
| Registered separable variant (V6$^*$) | 0.1044 [0.0915, 0.1176] | 0.386 [0.374, 0.398] | 0.0305 [0.0292, 0.0319] |
| Drug mean | 0.1273 [0.1163, 0.1388] | 0.297 [0.283, 0.310] | 0.0348 [0.0331, 0.0367] |
| Linear skeleton | 0.0907 [0.0786, 0.1027] | 0.376 [0.364, 0.388] | 0.0320 [0.0305, 0.0337] |
| Neural-bridge (NPS) skeleton | 0.0901 [0.0780, 0.1021] | 0.375 [0.363, 0.387] | 0.0319 [0.0305, 0.0336] |
| Kronecker model, full | 0.0906 [0.0778, 0.1036] | 0.383 [0.370, 0.396] | 0.0308 [0.0295, 0.0324] |
| Kronecker drug part | 0.1459 [0.1329, 0.1591] | 0.296 [0.281, 0.310] | 0.0341 [0.0327, 0.0358] |

#### C.2 Partitions of the development bench

Every partition below is drawn inside the training rows of the development bench: the inner split for model selection (Table S16), the plate pairs that give a proxy-free truth (Table S17) and the leave-drug-group-out folds for unseen drugs (Table S18).

**Table S16: Inner split, step by step** (Addenda C2, B2, P; App. R). Known biases, accepted before the runs: the hold rows are also the neural checkpoint set (this favours V5, V5c and V5k); the skeleton's basis uses all training rows; the Kronecker hyper-parameters were chosen on a training hold-out that may overlap this one.

| Step | What is done | Output | Count |
|---|---|---|---|
| 1 | Load the development bench; set every validation and test target to missing. | training rows | — |
| 2 | Candidates: training, non-DMSO rows with $W_u$ and $\geq 10$ cells. | `fit_all` | 14,334 candidates |
| 3 | A uniform draw per candidate (seed 20261020); a row drawn below 10% goes to hold if it has $\geq 20$ cells and is dropped otherwise; every other candidate is a fit row. | fit and hold rows | fit 12,893; hold 1,417 (300 drugs); dropped 24 |
| 4 | $R_u$: every hold row plus up to 24 fit rows of each unit with a hold row (seed $2061 + u$), the same for every model; $\hat{s}_u$ is the mean prediction over $R_u$ ($R_u$ is unrelated to the instrument set $\mathcal{R}_{u,-d}$ of Table S48, and $\hat{s}_u$ to the skeleton $s_r$). | inner evaluation rows | 7,849 rows |
| 5 | $\mathcal{O}(r)$: up to 20 training, non-DMSO rows of the unit with $n \geq 20$ and another drug (permutation seeded by the row index). | $\text{gap}_w$ references | up to 20 per row |
| 6 | DMSO sets of the noise models and the NPS bridge: each unit's training DMSO cells, subsampled above a cap (`SET_CAP=200`, seed 20261022); V5's set encoder reads every training DMSO cell of the unit, without this cap. | DMSO sets | — |
| 7 | Use: neural checkpoints by hold MSE; inner tables by paired drug bootstrap (2,000 draws, seed 2061). | `dilution_CB.json` (Table S56) | 1,417 rows, 300 drugs |

**Table S17: Development plate pairs, step by step** (E1 family; Fig. S2, Table S35). Every pair row is a training row (asserted). The bridge basis uses all training rows and is shared by truth and estimators; the intervals condition on the plate design (App. B.1). The validation plate pairs are those of Table S14(a).

| Step | What is done | Output | Count |
|---|---|---|---|
| 1 | Eligible rows: inner fit and hold rows with $n \geq 20$ (training, non-DMSO, with $W_u$). | eligible rows | 14,060 rows |
| 2 | Pair: the same (drug, line) in units of different plates; truth $D = PY_a - PY_b$ in the 20-component bridge basis. | pair table | 2,250 pairs, 56 drugs, 50 lines, 6 plates, 5 plate pairs |
| 3 | Plate composition: the replicate component on plates 6 and 14, the rest on plates 3, 9, 12 and 13 (pairs on the replicate plates probably share wells; App. J.4). | pairs by component | 1,667 pairs (43 drugs; 74% of all); 583 pairs (13 drugs) |
| 4 | Cross-fitting: folds by base drug name (salt twins together; seed 20261022); each estimator is refit without the fold's drugs. | cross-fitted predictions | 5 folds |
| 5 | DMSO noise from each unit's DMSO cells or its DMSO wells, with random split halves (seed $20264022 + s$). | $\Sigma_c$, reliability, noise ceiling | 300 units; 20 splits |
| 6 | Further folds of the follow-ups: unit folds (E1.n), unit cross-validation folds (E1.dr), connecting-drug halves (E1.g). | cross-fitted denoisers, fusion covariance | E1.n: 5 unit folds, seed 20266022; E1.dr: 5 folds, seed 20261054; E1.g: 20 splits, seed $20268022 + s$ |
| 7 | Inference: drug-cluster bootstrap; unit-pair and plate-pair blocks added post hoc. | `e1.json`, `e1k.json`, `e1r.json`, `e1t.json` | 2,000 draws, seed 2061 |
| 8 | Post hoc (protocol R2.0, written after the new-plate test was read): leave-one-plate-out jackknife over the plates, its null simulation, and the ratio of summed errors (App. J.2, App. K). | plate-level $p$-values (App. Table S7) | 6 plates |

**Table S18: Unseen-drug folds, step by step** (leave-drug-group-out; Sec. Ext. 6.6, App. S.2, Fig. S3). The evaluation rows are the held-out drugs' training rows; no validation or test row is used. Caveats. (i) The principal components of the drug embedding and the drug-similarity kernels use the features of all bench drugs, held-out drugs included (features only, no response). (ii) Settings chosen on responses that included held-out drugs' rows: the NPS bridge's ridge and step count (once, on the whole inner fit; common to every model) and the Kronecker hyper-parameters (development bench, with $\text{gap}_w$ references that included validation rows; App. B.1). The evaluation is therefore transductive in drug features and in these settings; no fitted parameter saw a held-out drug's rows, and every other drug-derived quantity is refit per fold. (iii) The static mean network trains to its plateau, while the dynamics model stops at a fixed step budget, which favours the static network.

| Step | What is done | Output | Count |
|---|---|---|---|
| 1 | Start from the inner fit rows (Table S16; training rows only). | fit drugs and rows | 12,893 rows |
| 2 | Groups: base names (the last parenthesised salt or hydrate removed, so salt twins merge) of the fit drugs with fit rows in $\geq 2$ lines. | drug groups | 286 groups of 302 bench drugs |
| 3 | Shuffle the groups (`default_rng(20261023)`); the $i$-th group goes to fold $i \bmod 5$; a fold holds every bench drug of its groups, salt twins with fewer lines included. | folds of held and seen drugs | per fold, in fold order: groups 58/57/57/57/57; held drugs 60/60/61/60/61; seen drugs 242/242/241/242/241 |
| 4 | Per fold: the held drugs' targets are set to missing; basis, instrument, $\Gamma$, two-way effects, component groups and the NPS bridge are refit without them; the held drugs leave both fit and hold (loss and checkpoint). | fold<f>/skel.npz, nps_fold.npz | fit rows 10,206–10,460 per fold; hold rows removed 256–311 per fold |
| 5 | Evaluation rows: the held drugs' training rows with $n \geq 20$ cells, every line. | fold<f>/eval_rows.npy | 2,885/2,643/2,927/2,687/2,918 rows (in fold order; 14,060 in all) |
| 6 | Drug sets: secondary = every evaluated drug; primary = without the cross-fold near-twin drugs; sensitivity = primary without drugs that have a seen analogue above the Tanimoto threshold of the scoring configuration (Morgan fingerprints). | primary, secondary and sensitivity analyses | drugs: secondary 302, primary 291, sensitivity 283; rows: 14,060, 13,591, 13,044 |
| 7 | Inner kernel-ridge $\lambda$: base-name group cross-validation over the seen drugs (`default_rng(20261023+1+f)`); the seen rows' signatures are out of fold. | $\lambda$ per fold, `sig.npz` | — |
| 8 | Dynamics model (P-TH-OOD): per fold trained on the seen drugs only (fixed step budget of its configuration; seeds `20261020`, `20261021`; a post hoc seed study adds further seeds, 4 in all, App. R), scored on the held drugs' evaluation rows; the permutation controls derange the inputs among held drugs. | `pth_ood.json` (Fig. S3) | runs: in the run grid of the configuration |

#### C.3 Other Tahoe benches: new plates, a held-out compound, replicate plates and well positions

The all-plates extract and the all-plates training bench both hold every Tahoe plate. The extract (Table S19) gives the new plates of the pre-registered new-plate test and the held-out compound; the all-plates training bench (Table S20) gives the replicate-plate and different-position truths.

**Table S19: All-plates extract, new plates and the held-out compound, step by step** (App. V). Caveat: 85% of the new-plate pairs come from Adagrasib, the compound already analysed on these plates in the held-out-compound test (block (c)), and the pairs of the other drugs lie on few plate pairs (App. B.1).

| Step | What is done | Output | Count |
| --- | --- | --- | --- |
| *(a) The extract* | | | |
| 1 | Every Tahoe plate, every dose and DMSO well, every line; at most `CAP=20` cells per (well, line), in the genes of the development bench; every well of a frozen held-out drug (any dose) and the frozen test samples are never extracted. | `allplates Xh.npz`, `obs.parquet` | labelled cells 1,037,127 (training, validation and test labels) |
| 2 | Label every cell with the group split (DMSO is training); assert that no cell belongs to the frozen test (re-derived with its seed). | labelled cells | frozen-test cells asserted absent |
| 3 | Drop validation, test and unmatched cells before any expression is read. | training cells | all plates 835,565; new plates 495,073 (24,371 treated (well, line) rows) |
| *(b) New plates (Addendum E1.f, pre-registered)* | | | |
| 1 | The plates outside the development bench (plates 1, 2, 4, 5, 7, 8, 10 and 11), never used in development; the bench plates give training DMSO for gene-space checks only. | new-plate set | 8 plates |
| 2 | Addendum E1.f written from metadata alone, before any expression of a pair was read: estimators, decisions F1–F4, predictions. | pre-registration | — |
| 3 | Pairs: the same drug, dose and line on a pair of new plates, `min_n=10` treated cells per row, and the unit has training DMSO. | new-plate pairs | 1,630 pairs, 4 drugs, 50 lines, 28 plate pairs, 1,151 unit pairs; Adagrasib 1,392 (85%); other drugs 238 on 4 plate pairs; fixed effects defined for 555 pairs |
| 4 | Freeze before any truth: $\hat{\Gamma}$ = mean of the development fold bridges, $\hat{\rho}$ and $\hat{\kappa}$ frozen, development basis; only the noise is re-estimated, from the new DMSO wells. | frozen settings (hashed) | 400 units, median 40 DMSO cells per unit |
| 5 | Score: relative error; line-cluster bootstrap; plate-pair and unit-pair clusters as sensitivity; also without Adagrasib. | `e1f.json` (Table S35, last column); new-plate parts of E1.g, E1.dr, E1.n | 2,000 draws, seed 2061; 50 line clusters |
| 6 | Post hoc (protocol R2.0, written after this test was read): leave-one-plate-out jackknife over the new plates, its null simulation, and the ratio of summed errors (App. J.2, App. K). | plate-level $p$-values (App. Table S7) | 8 plates |
| *(c) Held-out compound (Addendum A, H3$'$; Adagrasib; pre-registered, fresh by compound, not by plate)* | | | |
| 1 | Training cells of the extract; rows = (well, line) with `min_cells=10` cells. | rows of every plate | — |
| 2 | Remove every Adagrasib row (any dose) from the basis, $W$, $Z$ and every $\Gamma$ fit. | fit rows | 39,698 rows in 698 units |
| 3 | Score the Adagrasib 0.05 $\mu$M rows of training lines that have this dose on $\geq 3$ plates, with $K \in \{5, 10, 20\}$ bridge components. | scored rows | 557 rows, 40 lines |
| 4 | Seal: the Adagrasib lines of validation groups are counted, not scored (a correction; App. V). | seal block | 70 rows of 5 validation lines |
| 5 | Line bootstrap (seed `10192`), all rows and the top tertile of the effect size. | H3$'$ result file (App. V) | — |

**Table S20: All-plates training bench, replicate plates and different positions, step by step** (pre-registered Addenda B1.1 and B1.10; Table S3, App. J.4). The registered B1.10 rule D3 has a sign error; both readings are reported (App. J.4); B1.10 registered the evaluations E-a (replicate plates), E-b (different positions) and E-c, which is deferred: it needs the plate-fold predictor DYN.1, which was not built, and no decision depends on it (Amendment B1.x-a).

| Step | What is done | Output | Count |
| --- | --- | --- | --- |
| *(a) The bench (DYN.0)* | | | |
| 1 | Well table of every Tahoe sample; drop the frozen samples (the rule of Table S12). | `wells.parquet` | samples: not recorded (the build record counts cells, rows, units and plates) |
| 2 | DYN.0 plate folds, fixed before any expression: label vectors drawn with `default_rng(2061)`, kept when each fold has 2–4 plates, chosen by a lexicographic balance score. | `tahoe14/folds.json` (hash in `ORDER.log`) | 5 folds; 36,155 valid label vectors among 200,000 draws, the chosen one has draw index 24,180; drugs per fold 150/149/150/150/150 |
| 3 | Extract at most `CAP=300` quality-controlled cells per (well, line), every plate and dose; sealed validation and test groups are counted, never stored. | `cells/<plate>/` | cells 11,572,825 (388,002 DMSO) |
| 4 | Build: rows = (well, line); only training rows carry $Y$; units, $W$ and $B$; sealed keys as counts only. | `bench/rows.parquet`, `means.npz`, `units.parquet` | 42,371 rows (1,400 DMSO), 700 units, 14 plates, 2,000 genes |
| 5 | Load: check the sha256 pins; assert that every row is training (row split and group label); the sealed-row file is never opened. | rows, $Y$ | — |
| 6 | Failed-well rule (Amendment B1.x-a): a well fails when its median $n_{\mathrm{total}}$ over its lines is below `fail_frac=0.10` times the median of the same drug $\times$ dose rows on the other plates (DMSO: all DMSO rows on the other plates), or below `fail_abs=20` cells when that drug $\times$ dose is on no other plate. | failed-well mask | 10 of 1,055 drug wells |
| *(b) Replicate plates (B1.1)* | | | |
| 1 | Training rows of the bench without failed wells. | allowed rows | — |
| 2 | Replicate units (a (drug, dose, line) at the same well on plates 6 and 14, not the plate $\times$ line unit $u$), with $n \geq 20$ on both plates. | replicate units | 1,706 units (same well: 1,706/1,706), 44 drug clusters, 49 lines |
| 3 | Both plates leave every fit: basis, $B$, $\Gamma$ and $\Sigma$ come from the other plates; the methods read only the replicate plates’ DMSO wells (positions 94/95). | fit set | — |
| 4 | Settings frozen and hashed before any treated row is read; truth = $PY$ on plate 14 minus $PY$ on plate 6 ($K = 20$). | `frozen.json`, `scores.json` | — |
| 5 | Drug-cluster bootstrap; Holm correction. | decisions D1–D3 (Table S3) | 2,000 draws, seed 2061 |
| *(c) Different positions (B1.10, E-b)* | | | |
| 1 | Candidates: cross-plate pairs of the same drug and line at different wells, both rows with $n \geq 20$, no failed well. | candidate pairs | 9,870 pairs (kept plus dropped in the next step) |
| 2 | Dose model from the other rows of the drug and line, never from the pair: zero at the same dose, else a mean difference or a log-dose slope; pairs without a dose model are dropped. | kept pairs | 9,321 pairs: 3,613 same dose, 5,708 dose-adjusted; dropped 549; 23 drug clusters; Adagrasib 2,652 pairs |
| 3 | Cross-fit: base-name drug folds (seed `20261022`); a fold’s rows are missing in every fit. | cross-fitted predictions | — |
| 4 | Position proxy: $W_{\mathrm{pos}}$ and $Z_{\mathrm{pos}}$ from the same well on other plates, with the DYN.0 plate folds. | position-proxy inputs | — |
| 5 | Descriptive subsets: pairs with plate 13 (its DMSO wells at 22/23 instead of 94/95), without plate 13, without Adagrasib. | subset scores | with plate 13: 6,395 pairs, 19 drugs; without: 2,926 pairs, 6 drugs; without Adagrasib: 6,669 pairs, 22 drugs |
| 6 | Drug-cluster bootstrap; Holm correction. | decisions D1–D3 (Table S3) | 2,000 draws, seed 2061 |

#### C.4 Time courses

A predictor-SDE family, not the main model, is also trained on the MIX-Seq trametinib time course, with a held-out time in each run (P-MX; Table S21); the paper shows the data and the split (Fig. S6(a,e)), and of these runs only the exploratory comparison of learned noises (App. T.1). The dynamics model of Fig. S3 is trained on the Tahoe development bench (Table S18). The sci-fate A549 dexamethasone time course, whose labelled RNA gives each cell an observed transition, is used for one exploratory check of the value of the noise term $G$ (App. T.2; Table S22, block (f)). Table S22 lists the other time-course protocols of the repository; apart from the leave-lines-out runs of that noise comparison and the sci-fate check, no result of them enters the paper. Further time-course sets were downloaded for design only and have no split.

**Table S21: MIX-Seq trametinib time course, held-out-time protocol (P-MX), step by step** [McFarland et al., 2020]. Public data, no seal. The held-out time is a test target only, but it is not a one-look test: many runs of the P-MX grid score the same held-out times (split record). The line filter also counts cells at the held-out time (metadata only, no expression).

| Step | What is done | Output | Count |
| --- | --- | --- | --- |
| 1 | Download the public release (figshare, MD5-checked) and extract the per-experiment matrices. | `raw/`, `extracted/` | files: in the MIX-Seq data record |
| 2 | Cell quality control: singlets of normal quality with a unique hash; treatment and time parsed from the hash. | clean cells of the trametinib experiment (`expt5`): DMSO and trametinib at every time, untreated at the last | in the MIX-Seq data record |
| 3 | Lines: a line is kept when every trametinib and DMSO condition has $\geq$`n_min` cells (`n_min=10`). | kept lines and cells | 22 lines, 13,298 cells; Fig. S6(e) |
| 4 | Held-out time of a run, in hours: `hold_times=[12]` (interpolation) or `[48]` (extrapolation, the last time); the other times are fit times. | fit times, held-out time | — |
| 5 | Isolate the held-out time: every condition at that time (trametinib, DMSO, untreated) is left out of the gene choice, the PCA basis, the start pool and every control statistic. | held-out cells (test) and basis cells, disjoint | 12 h held out: 1,886 held-out, 11,412 basis cells; 48 h: 4,813 and 8,485 (Fig. S6(e)) |
| 6 | Fit and validation halves: the trametinib cells of each (line, fit time) permuted (seed `20261107+pred.seed`); the first half fits (loss), the second half picks the checkpoint. | fit and validation halves | — |
| 7 | Test: the trametinib cells of every kept line at the held-out time, simulated from that line's DMSO cells; scored at the chosen and the last checkpoint (relative energy distance, line bootstrap). | test scores (reported only in App. T.1) | the 22 kept lines |

**Table S22: Other time-course protocols of the repository**, step by step. The paper reports exploratory, post hoc results of block (a), the leave-lines-out runs of the learned-noise comparison (App. T.1), and of block (f), the sci-fate check of the value of the noise term $G$ (App. T.2). No result of the other protocols enters the paper: they are exploratory runs whose questions this paper does not ask, listed so that the reader knows they exist and every time-course split is on record. The early MIX-Seq analyses used a basis fitted on all cells, targets included (transductive); the P-MX protocols do not.

| Step | What is done | Output | Count |
| --- | --- | --- | --- |
| *(a) MIX-Seq trametinib, leave-lines-out (P-MX LOLO)* | | | |
| 1 | Quality control and line filter as in Table S21. | kept lines | as there |
| 2 | Permute the lines (`default_rng(20261108)`); fold $k$ = `perm[k::5]`. | line folds | in the LOLO run grid |
| 3 | A fold's trametinib cells at every time leave the gene choice and the basis; its DMSO and untreated cells may enter. | basis without the held lines' treated cells | — |
| 4 | Train on the other lines; the held lines' skeleton is transferred by DMSO features (mean, nearest lines or ridge); test: the held lines' treated cells at every time, from their DMSO. | per-fold test scores | in the split record |
| *(b) MIX-Seq early analyses (MX-D, MX-B, MX-G) and cross-drug units (MX-X)* | | | |
| 1 | Quality control as above; basis from all cells; MX-X adds the bortezomib, idasanutlin and trametinib arms of `expt1` and the BRD3379 arm of `expt3`. | response paths per line | in the MIX-Seq data record |
| 2 | MX-D: a time held out within each line, or a line held out; MX-B and MX-G: a new line or the held-out time; MX-X: each (drug, experiment) unit held out, units of its drug out of its training set. | per-protocol scores | — |
| 3 | Correction (2026-11-07): `expt1` and `expt5` share their line pool, so the `expt1` trametinib unit is a replicate, not a cross-pool transfer (an earlier cross-pool reading in the repository is withdrawn). | — | — |
| *(c) sci-Plex3, A549 [Srivatsan et al., 2020]* | | | |
| 1 | Keep the A549 cells at the anchor and the target time of the file (`time` in `{24, 72}`). | cells | in the time-course result file (`sp.data`) |
| 2 | Split: the replicate labels (main variant); a random cell split as comparison (seed `20261107`). | halves | — |
| 3 | Basis (genes, within-plate PCA) from vehicle and anchor-time cells only. | basis | — |
| 4 | Evaluable (drug, dose): anchor-time debiased signal-to-noise $\geq 1$, present in both halves; target-time cells never enter the selection. | evaluable conditions | in the time-course result file |
| 5 | Leave one drug out: fit the anchor-to-target transfer on one half of the other drugs, score on the other half of the held drug; both roles averaged. | transfer scores | — |
| *(d) sci-fate, A549 and dexamethasone: random-halves kinetics (not reported)* | | | |
| 1 | Cell quality control (doublet score, UMI count, gene types). | cells per time | in the time-course result file (`sf.data`) |
| 2 | Random cell halves within each time, repeated (`default_rng(20261108+s)`). | estimating and scoring halves | in the time-course configuration |
| 3 | Genes and kinetics from the estimating half; forward and backward one-step predictions scored on the other half. | kinetic scores | — |
| *(e) NCI TPW (bulk arrays)* | | | |
| 1 | Read the series matrices; filter probes on vehicle arrays only. | arrays and probes | in the NCI TPW result file |
| 2 | Response = treated minus the vehicle of the same series, line and time; noise from the dose pair of a series and line. | responses, noise | — |
| 3 | Basis from anchor-time responses only; leave one agent out for each time transfer; no random draw. | transfer scores | — |
| *(f) sci-fate, A549 and dexamethasone: value of the noise term $G$ (exploratory, post hoc; App. T.2)* | | | |
| 1 | Cell quality control of the labelled-RNA time course; a principal-component basis of the fit-time cells. | cells and genes | 7,404 cells, 1,450 genes |
| 2 | Fit times 0, 2, 4 and 8 h; 6 h (interpolation) and 10 h (extrapolation) are held out of the decay rates, the basis, the technical (thinning) null, the per-time translation and training. | fit and held-out times | — |
| 3 | Look-back state: first-order decay of the old RNA at per-gene rates fitted at the untreated steady state gives each cell's state one labelling window earlier, so each cell carries an observed transition. | transitions | — |
| 4 | Train the one-step transition model with a learned drift and each form of $G$ (arms sf-F1, sf-G1, sf-G2, sf-F2, sf-G0b, sf-G1b, sf-G2b; App. P.1). | per-arm models | 3 training seeds |
| 5 | Score the held-out times: transition negative | Table S74 | clusters: 62 and 64 |

#### C.5 Published benchmarks

The comparison models’ own data sets are used with their own files and splits (Tables S23–S25); the runs were made in a separate software environment, and their stored results are imported with checksums (App. X); their counts are printed by the generated tables (Tables S64, S66–S68) or held by each task’s `task.json`. No Tahoe data and no sealed row enter them. The GEARS model was not run on these benchmarks (it would need GPU runs on every W3 set and split seed; none was made), and no registered W3 decision compares with it (the decisions compare with the perturbation mean and the linear and additive models); only its split is used. CPA was run only post hoc on W1 and State only post hoc on W2 (Tables S66, S67); their files and splits are used.

**Table S23: W1: scGen and CPA context-transfer sets, step by step** (A1 Kang PBMC IFN-$\beta$ [Kang et al., 2018], A2 Haber *H. polygyrus* and A3 Haber *Salmonella* [Haber et al., 2017], A4 Hagai LPS across species [Hagai et al., 2018]; A5 Kang with CPA’s files). Kang to Zheng (study transfer) has no measured stimulated cells and is not scored.

| Step | What is done | Output | Count |
| --- | --- | --- | --- |
| 1 | Build each task from each benchmark paper’s own processed files and gene space; prediction $= W + d$ with $W$ the control mean of the target context’s training part. | `task.json`, `truth.npz` | A1 16,893 cells $\times$ 6,998 genes; A2 5,951 cells $\times$ 7,000 genes; A3 5,010 cells $\times$ 7,000 genes; A4 77,642 cells $\times$ 6,619 genes; A5 13,576 cells $\times$ 5,000 genes |
| 2 | Folds: leave one context (cell type or species) out; every perturbed cell of the held context leaves training; its control cells are the input. | a fold per context | folds per set: header of Table S66 |
| 3 | Inner hold-out: the training contexts’ stimulated cells of `valid_*.h5ad`; for A1, whose validation file is a subset of its training file, a fixed random sample of the training contexts’ stimulated cells. The Kronecker hyper-parameters are chosen instead by leave-one-training-context-out inside the training contexts (Pearson-delta). | V5-ext checkpoint set | in the pre-registration (Addenda W, W.1) |
| 4 | Test: the held context’s stimulated cells of `train_*.h5ad`, scored once per model; no choice is made on test rows. | Pearson-delta $r$ (primary), MSE, scGen $R^2$, split-half ceiling | — |
| 5 | Decision: the folds of A1–A4 pooled, the fold as unit; paired bootstrap; shuffled-context Kronecker as control. | ours minus perturbation mean (Table S64) | decision units: header of Table S64 |
| 6 | A5: CPA’s split_<type> columns (train, valid, ood; ood = the held-out stimulated cells), CPA’s preprocessing; reported separately, not pooled. | last column of Table S66 | folds: header of Table S66 |

**Table S24: W2: Replogle–Nadig few-shot cell-line transfer, step by step** [Replogle et al., 2022] (State’s files and folds; the State model itself was run here only post hoc, Table S67).

| Step | What is done | Output | Count |
| --- | --- | --- | --- |
| 1 | State’s file of the lines K562, RPE1, HepG2 and Jurkat; gene space = State’s highly variable genes (`obsm['X_hvg']`); control = the line’s non-targeting cells. | cells $\times$ genes | 643,413 cells $\times$ 2,000 genes |
| 2 | Folds: State’s `.toml` of each held line; its listed test perturbations are the test; its other perturbations and every perturbation of the other lines train (few-shot). | a fold per held line | test keys 4,058 over the folds (K562 968, RPE1 1,061, HepG2 945, Jurkat 1,084) |
| 3 | Rows = (gene, line) with `n>=10` cells; inner hold-out = a random tenth of the training rows (seed `20261021`). | fit and hold rows | hold rows K562 490, RPE1 477, HepG2 513, Jurkat 441 |
| 4 | Decision unit = target gene, averaged over the folds where it is test; a win must beat both the perturbation mean and the two-way model. | $\text{gap}_w$ decision | genes: header of Table S64 |
| 5 | Control: gene labels shuffled within the held line’s test set (scorer check). | control row | — |

**Table S25: W3: GEARS sets, step by step** (C1 Norman CRISPRa [Norman et al., 2019], C2 Adamson [Adamson et al., 2016], C3 Dixit [Dixit et al., 2016], C4 and C5 Replogle K562 and RPE1 [Replogle et al., 2022]; GEARS’ simulation split [Roohani et al., 2024]; the GEARS model itself was not run here, for the reason given in the text above). The split is a re-implementation not checked against the `gears` package.

| Step | What is done | Output | Count |
|---|---|---|---|
| 1 | GEARS’ files as given (GEARS’ gene space); the context label fixed (Adamson and Norman are both labelled K562); GEARS’ GO filter as in `PertData.load`; pickles read with a restricted unpickler. | cells $\times$ genes; dropped conditions in `task.json` | C1 89,357 cells $\times$ 5,045 genes; C2 65,899 cells $\times$ 5,060 genes; C3 43,401 cells $\times$ 5,012 genes; C4 162,246 cells $\times$ 5,000 genes; C5 161,423 cells $\times$ 5,000 genes; conditions dropped by the GO filter: C1 7, C2 5, C3 1, C4 5, C5 9 |
| 2 | GEARS’ simulation split re-implemented (legacy `numpy` generator; seeds `1`–`5`) with `train_gene_set_size=0.75`, `combo_seen2_train_frac=0.75`; validation = the same procedure inside training (`0.9/0.9`). | per-seed train, validation and test | test keys over the seeds: C1 561, C2 105, C3 25, C4 1,360, C5 1,920 |
| 3 | Test keys: GEARS test conditions with `n>=10` cells; inner hold-out = GEARS’ validation conditions (masked only for hyper-parameter choice); training rows = train and validation; control cells are training data. | per-seed keys | — |
| 4 | Decision S (unseen single genes): C2, C4 and C5 pooled; unit = (data set, gene), averaged over the seeds where it is test; a win must beat both the perturbation mean and the linear model; C3 and the Norman singles descriptive. | $\text{gap}_w$ decision | units: header of Table S64 |
| 5 | Decision P (Norman pairs; subgroups by how many genes of the pair were seen): unit = pair; Pearson-delta; a win must beat both the additive model and the perturbation mean. | pair decision | units: header of Table S64 |
| 6 | Leakage guards: the response kernel uses training shifts only; E5 removes each perturbed gene from the read-out and recomputes the decisions. | E5 decisions (App. V) | keys affected: 516 of 1,360 (C4), 820 of 1,920 (C5) |

#### C.6 Prior knowledge and its leakage guards

Drug and line features come from sources outside the screen. Each block of Tables S26 and S27 contains the step that keeps the source from carrying a held-out response (marked *Guard*, or the per-fold refit on seen drugs).

**Table S26: Prior knowledge on drugs, step by step** (our models' drug embedding $E_d$, App. P; the kernel-ridge and Kronecker views; the drug views of Fig. S9(c)). Coverage of every view (drugs with a feature, of the 302 bench drugs) is printed in the Count column (drug-view coverage record).

| Step | What is done | Output | Count |
|---|---|---|---|
| *(a) Morgan fingerprints (structure)* | | | |
| 1 | Fingerprints of every non-DMSO bench drug (frozen held-out drugs already removed); a drug without a fingerprint record gets a zero vector. | fingerprint matrix | bench drugs 302; fingerprint coverage 293 |
| 2 | Unsupervised principal components over all bench drugs, scaled by their spread across drugs: the structure part of $E_d$; in the unseen-drug folds this includes the held drugs (features only, never a response). | $E_d$, structure part | components: App. P |
| 3 | Tanimoto kernel (structure view) of kernel ridge and Kronecker; fitted on seen drugs per fold. | structure view | — |
| 4 | Guard: the sensitivity drug set drops held drugs with a close seen analogue (Table S18). | sensitivity set | 283 drugs kept |
| *(b) ChEMBL target occupancy and mechanisms (measured) [Zdrazil et al., 2024]* | | | |
| 1 | Occupancy at the 5 $\mu$M bench dose, $c/(c+K)$ with $K$ from the median pChEMBL value; maximum per (drug, gene). | drug $\times$ target occupancy | occupancy view 276 drugs; measured-record matrix 281 |
| 2 | Unsupervised principal components over all bench drugs: the occupancy part of $E_d$. | $E_d$, occupancy part | components: App. P |
| 3 | Per fold: occupancy view of kernel ridge, $k$-nearest-neighbour baseline on occupancy; $\lambda$ by inner base-name cross-validation on seen drugs only. | held drugs' $\hat{a}_d$ | — |
| *(c) Predicted binding (nearest-neighbour fill, Uni-Mol [Zhou et al., 2023], affinity predictor, complex structure)* | | | |
| 1 | Guard: the ChEMBL reference library is cleaned of every Tahoe compound (molecule id, salt and parent, InChIKey block, identical fingerprint), so each Tahoe drug is treated as new. | cleaned library | — |
| 2 | Fill only drugs without a measured record; same occupancy transform; measured targets only. | predicted occupancy | nearest-neighbour fill 299, Uni-Mol 299, affinity predictor 299, complex structure 9 drugs |
| 3 | Per fold as cosine views; kernel ridge on seen drugs; null N1 permutes the held drugs' similarity rows. | $\mathrm{gap}_w$ gain and null | — |
| *(d) LINCS L1000 consensus and knockdown views [Subramanian et al., 2017]* | | | |
| 1 | Match drugs by exact name, else by a unique base name. | matched drugs | consensus 222; knockdown $\times$ occupancy 276, shRNA 265, mechanism-signed 161 drugs |
| 2 | Landmark genes; preferred time point; dose-weighted mean per (drug, cell), then the mean over cells: the same-compound consensus. Knockdown views: knockout, shRNA or overexpression signatures of the targets, weighted by occupancy or signed by mechanism. | drug signatures | — |
| 3 | Guard: built without reading any Tahoe expression, split or seal file; per fold centred on seen covered drugs only; cosine; kernel ridge on seen drugs; null N1. | $\mathrm{gap}_w$ gain and null | — |
| *(e) Chemistry and language views (conformer, physico-chemical and xTB [Bannwarth et al., 2019] descriptors, LLM embeddings, MoA)* | | | |
| 1 | From drug identity only (structure, name, description, Tahoe MoA label); no Tahoe response. | drug features | conformer 302, physico-chemical 297, LLM name 302, LLM description 302, MoA 144 drugs |
| 2 | Descriptor views standardised and reduced per fold on seen covered drugs; stored embeddings centred over all drugs; cosine; kernel ridge on seen drugs; null N1. | $\mathrm{gap}_w$ gain and null | — |

**Table S27: Prior knowledge on targets and cell lines, step by step** (Addendum I.3, App. V; line context of Fig. S9(d)). The unseen-drug folds hold out drugs, not lines, so every line's context is an allowed input.

| Step | What is done | Output | Count |
|---|---|---|---|
| *(a) ESM-2 (650M) target view [Lin et al., 2023] (Addendum I.3, pre-registered)* | | | |
| 1 | Drug vector = occupancy-weighted mean of the ESM-2 (650M) embeddings of its measured targets (sequences from ChEMBL). | target view | 281 of 302 drugs covered |
| 2 | Kernel-target alignment on training drugs, with a permuted-identity control. | alignment ranking | — |
| 3 | Guard: leave-identity-out folds of the drug-view study (not the unseen-drug folds), training drugs only; non-training targets set to missing; $\text{gap}_w$ references from training rows. | $\text{gap}_w$ against the global drug mean | — |
| *(b) Cell-line context (DepMap [Tsherniak et al., 2017] CRISPR dependency, RNA and mutations; proteomics; RPPA)* | | | |
| 1 | Map the Tahoe lines to the identifiers of each source, cross-checked by RRID. | line table | in the line-context build record |
| 2 | Quality control and processed tables per source. | dependency, RNA, mutation, protein, RPPA tables | lines / genes covered: dependency 38 / 1,032, RNA 47 / 1,051, mutation 49 / 1,010, protein 48 / 776, RPPA 45 / 52 |
| 3 | z-score per gene over the covered bench lines, missing as zero, centred across lines (only line differences enter). | $c(l, t)$ | — |
| 4 | Guard: per fold, the gain and direction terms are fitted on the seen drugs' fit rows only, $\lambda$ by inner group cross-validation; nulls permute lines or targets. | held drugs' context terms | — |

#### C.7 Models

Tables S28–S32 list every model of the paper: what it is trained on, what it is evaluated on, what it reads, who implemented it and where it is reported. Each model, correction and code is defined in the key of App. P.1. “Ours” means code written for this paper (scripts of the earlier code base, ledger imports, or the release code); “official code” means the published package, run by our driver script.

#### C.8 Notes on the held-out sets, the metrics, the intervals and the tiers

Which held-out sets does the paper use, what does $\mathrm{gap}_w$ penalise, and what does each evidence tier of App. A.2 mean? The notes below answer in short; the sets, rows and models themselves are listed step by step above.

**Plate pairs.** *Development*: 2,250 pairs of training rows (one drug and line on two plates; 56 drugs, on 6 plates) on the development bench; every estimator is refit without the pair’s drug (5 folds), and the DMSO readings come from 300 units with two wells each. *New plates*: 1,630 pairs (4 drugs, 50 lines) on the 8 Tahoe plates outside this bench, training groups only, estimators frozen (App. V). *Held-out compound*: Adagrasib on all plates, held out of every fit, scored on training lines only. The score is the relative error $\|\hat{D} - D\|^2/\|D\|^2$ (1 for predicting no difference).

**Held-out rows and models.** *Inner split*: 1,417 held-out training rows of 300 drugs (App. R). *Unseen drugs*: leave-drug-group-out folds, 291 drugs. *External*: the scGen/CPA, Replogle–Nadig and GEARS sets [Kang et al., 2018, Haber et al., 2017, Hagai et al., 2018, Replogle et al., 2022, Norman et al., 2019, Adamson et al., 2016, Dixit et al., 2016] (App. Table S65). Models: the drug mean (of $Y - W$ over the drug’s training lines), the two-way additive model, a per-drug ridge on line embeddings [Ahlmann-Eltze et al., 2025], the linear skeleton, the Kronecker model and its drug part, CPA, scGen and State (official code, our training groups), our model and its separable variant, and kernel ridge on drug views for unseen drugs (definitions: App. P.1; plain meanings: App. W.1).

**Full prediction and drug specificity.** $r_{\mathrm{line}}$ correlates $\hat{Y}_r - m_l$ with $Y_r - m_l$ across genes, and MSE is the mean squared error: both score the whole prediction, plate included. Drug specificity is scored by $\mathrm{gap}_w$: how much better the prediction’s shift correlates with its own row’s shift than with the shifts of up to 20 other drugs on the same unit (the same drugs for every model),

$$\mathrm{gap}_w(r) = \mathrm{corr}_g(\hat{Y}_r - W_u,\, Y_r - W_u) - \mathrm{mean}_{j \in \mathcal{O}(r)}\, \mathrm{corr}_g(\hat{Y}_r - W_u,\, Y_j - W_u).$$

The same-plate references cancel the plate. Metrics are averaged over a drug’s rows, then over drugs. A prediction splits into the part shared by the unit’s drugs and the unit-centred rest, $p_r = \hat{s}_u + \hat{\delta}_r$:

**Proposition S2** ($\mathrm{gap}_w$ dilution)**.** $\mathrm{gap}_w(p_r) = \pi_r\, \mathrm{gap}_w(\hat{\delta}_r) + \epsilon_r$, *where* $\pi_r = \|\tilde{\hat{\delta}}_r\|/\|\tilde{p}_r\|$ *is the drug-specific share of the prediction (tilde: centred across genes) and the norm-weighted sum of* $\epsilon_r$ *over a unit is zero when each row is compared with all the others.*

So $\mathrm{gap}_w$ penalises a model for the share of its prediction that is common to the unit’s drugs, even when that part is right, and $\mathrm{gap}_w(\hat{\delta})$ is the scale-honest score. Centring targets at the perturbed-row centroid [Viñas Torné et al., 2026] instead keeps the plate in every target (App. Cor. S7).

**Intervals and tiers.** Intervals are 95% drug-bootstrap intervals (2,000 draws), differences paired per drug (per line on the new plates, 50 lines). We call a difference higher or lower only when its interval excludes 0, otherwise “no clear difference”. Hypotheses and decision rules were written to a pre-registration file before the runs they govern; deviations are logged and first scores kept. Tiers: **Confirmatory**: the one sealed-test look. **Pre-registered on fresh plates or a fresh compound**: frozen corrections on the new plates; and the compound held out of every fit, which is fresh by compound, not by plate (its rows on every plate, the new ones included, were used in that test). **Pre-registered prospective**: predictions for new data fixed from target-free diagnostics before any of their truths was built (only the prospective L1000 test, App. O). **Pre-registered, development**: validation rows (74 distinct models and configurations, the baselines included, were scored on them before the seal, so the rows were also used to select models; Table S76), inner split, plate pairs, unseen-drug folds. **Pre-registered replication**: the second-screen replication (App. O), frozen before

**Table S28: Models on the development bench and the sealed looks.** Fit rows, validation rows and the inner split as in Tables S13–S16. Like CPA's early stopping and State's checkpoint, the early variants V0–V3 chose their checkpoint on validation rows. Exploratory runs on the inner split (R1–R12, S1–S4, D0, D1) are keyed in Table S49; the rows below list those that a table of results prints.

| Model | Trained on | Evaluated on | Inputs | Implementation | Reported in |
| --- | --- | --- | --- | --- | --- |
| Plate DMSO only | no fit | validation rows | $W_u$ | ours | Table S62 |
| Drug mean | fit rows | validation rows; inner hold; both looks | $W_u$, drug identity | ours | Tables S6, S62, S56, S59, S60 |
| Two-way additive | fit rows | validation rows | $W_u$, drug and line identity | ours | Tables S6, S62 |
| Line-embedding ridge | fit rows; $\lambda$ on a random tenth | validation rows | $W_u$, drug identity, line DMSO principal components | ours, after Ahlmann-Eltze et al. [2025] | Table S62 |
| Linear proximal bridge (linear skeleton) | fit rows (inner fit rows inside V4 and V5) | validation rows; inner hold; validation look; test look | $W_u$ through $\Gamma$, other drugs of the unit (instrument), drug, line | ours (2SLS) | Tables S6, S62, S56, S59; App. P |
| Proximal Kronecker, full and drug part | training (drug, line) cells; hyper-parameters ($\lambda$, $b_1$ of App. Q, views) by $\mathrm{gap}_w$ on a training hold-out whose references included validation rows (App. B.1) | validation rows; inner hold; validation look (drug part, alone and in the blend); test look | drug views (chemistry, occupancy, MoA), line effects; plate term in the full model only | ours | Tables S6, S62, S56, S59, S60 |
| CPA 0.8.8 [Lotfollahi et al., 2023] | bench training cells; validation cells as its validation loss (early stopping) | validation rows; validation look | counts, drug label, line and plate covariates, same-unit DMSO cells as source | official code | Tables S6, S62, S60 |
| scGen 2.1.0 [Lotfollahi et al., 2019] | training cells only; early stopping on scvi's internal training hold-out | validation rows; validation look | drug and line labels, same-plate DMSO pairing (no plate covariate) | official code | Tables S6, S62, S60 |
| State, arc-state 0.11.1 [Adduri et al., 2026] | from scratch on the bench training cells (no pretrained checkpoint used); its file also holds the validation groups, listed as its few-shot val and test sets (not trained on), whose validation loss picks `best.ckpt` | validation rows; validation look | drug label, line as cell type, plate as batch, the unit's DMSO cells as control pool | official code | Tables S6, S62, S60 |
| Our model V4, V5 and ablations | inner fit rows; checkpoints on inner hold rows | validation rows; inner hold (V5, V5c, V5k); validation look (V5, pre-seal reference); test look (V5, seed `1`) | the unit's DMSO cells (set encoder), $W_u$, linear skeleton, drug embedding $E_d$, line one-hot; V5 adds the measured signature | ours (CPU and GPU runs) | Tables S6, S63, S62, S56, S60, S59 |
| Early variants V0–V3 (iVAE [Khemakhem et al., 2020]) | training rows with $n \geq 20$ cells and a DMSO source; checkpoint by the MSE on validation rows | validation rows | V0 pooled line DMSO start; V1 same-plate start; V2 adds the bridge moment; V3 the far field and virial identities | ours | Table S62 |
| Separable variant V6, V6$^*$ (shallow) | inner fit rows; checkpoints on inner hold rows | inner hold; the test look (V6$^*$) | as V5, but on the NPS skeleton; drift split into a plate part and a plate-free drug part | ours | Tables S59, S15; App. V |
| Separable, learning-rate run R5 (Addendum P.3) | as V6 | inner hold | as V6 | ours | Table S59; App. V |
| Neural-bridge (NPS) skeleton | inner fit rows (bridge and two-way effects) | inner hold; the test look | $W_u$, the unit's DMSO latent cells through the neural bridge, instrument, drug, line | ours (ledger) | Table S15; App. V |
| V5+ runs S1–S4 (Addendum P.6; exploratory) | inner fit rows, trained as R7 | inner hold | as V5; S1, S2 add $\mathcal{L}_x$, S3 a denoised signature, S4 both | ours | App. V |
| V5, [illegible] | inner fit rows, unit [illegible] | inner hold | as V5 | ours (release [illegible] | App. R |

**Table S29: Plate-correction estimators.** Every truth is made of training rows; development pairs as in Table S17, new plates and the held-out compound as in Table S19, replicate plates and positions as in Table S20.

| Model | Trained on | Evaluated on | Inputs | Implementation | Reported in |
| --- | --- | --- | --- | --- | --- |
| No correction; DMSO subtraction | no fit | every plate truth; L1000 replication and prospective lines | the DMSO wells of the pair's units | ours | Fig. S2; Tables S35, S3, S4, S5; main Fig. 3 |
| Identify only: free 2SLS bridge $\hat{\Gamma}\Delta w$; ridge bridge (the predictors' skeleton) | inner fit rows without the fold's drugs | development pairs; new plates (fold bridges averaged, frozen) | DMSO reading, other drugs of the unit (instrument) | ours | main Fig. 2; Table S35 |
| Denoise only (Wiener filter, $\Gamma = I$), alone or times $\hat{\rho}_{\mathrm{tr}}$ | noise from the unit's DMSO wells, as for identify-then-denoise; $\hat{\rho}_{\mathrm{tr}}$ from the free bridge | development and new-plate pairs | DMSO wells | ours | main Fig. 2; Table S2 |
| Other-drug median $Z_a - Z_b$ (post hoc on Tahoe) | no fit | development and new-plate pairs; L1000 replication and prospective lines | the unit's other drug wells | ours | main Figs. 2, 3; Tables S2, S4, S5 |
| Scalars $\hat{\kappa}$, $\hat{\rho}\hat{R}$, $\hat{\rho}\hat{R}_{\mathrm{well}}$; $\hat{R}\times$neural bridge | $\hat{\kappa}$: other folds' pair truths (supervised); $\hat{\rho}\hat{R}$: free bridge and DMSO split halves | development and new-plate pairs; validation Part B ($\hat{\kappa}$) | DMSO difference | ours | Tables S35, S60; App. V |
| Identify-then-denoise (free bridge, matrix Wiener filter) | bridge on fit rows; noise from the unit's DMSO cells or wells | development pairs; new plates (frozen); replicate plates; positions; validation Part B; L1000 replication and prospective lines | DMSO wells, instrument | ours | Fig. S2; Tables S35, S3, S60, S4, S5 |
| Unit fixed effects | fit rows, the pair's drug left out | development and new-plate pairs | drugs shared by the pair's plates | ours | Table S35 |
| Neural bridge (NPS); KDE and score-network denoisers | inner fit rows; NPS: refit without the fold's drugs, ridge and steps fixed once on the whole inner fit (validation Part B: the bridge of the whole inner fit) | development pairs; validation Part B (NPS) | the unit's DMSO latent cells, instrument | ours (ledger) | Tables S35, S60; App. V |
| Fusion (E1.g), doubly robust (E1.dr), per-component denoisers (E1.n) | development training rows; frozen before the new-plate truths | development pairs (exploratory); new plates (pre-registered) | as identify-then-denoise; shared drugs (fusion, DR) | ours | Table S35; App. V |
| ComBat [Johnson et al., 2007]; our port of RUV-III [Molania et al., 2019, 2023]: the unwanted-factor basis $V_k$ (top right singular vectors of the residuals of replicate groups, drug $\times$ dose $\times$ line with the DMSO rows grouped by line, every bridge coordinate a negative control; $k$ chosen by leave-one-plate-out error), applied to the DMSO difference of the plate pair | the other plates of the all-plates training bench | replicate plates | DMSO rows, the other plates | ours (ports) | Table S3 |
| RUVs, DMSO z-normalisation (B1.1 comparators) | RUVs: the DMSO wells of the fit plates; z-normalisation: no fit | replicate plates | DMSO wells and cells; z-normalisation also the treated row on plate 6 | ours (ports) | relative error on the replicate plates, on the scale of Table S3: RUVs 1.042, z-normalisation 0.726 (release group `b1_1`) |
| Well-position proxy | base-name drug folds of the same bench (E-b); the fit plates (E-a, replicate plates) | different positions; replicate plates | the same well on other plates as negative control | ours | Table S3; App. J.4 |
| $H3'$ bridges ($\Gamma\, dW$, $dW$ and zero) | the all-plates extract without Adagrasib | Adagrasib rows of training lines | DMSO deviation, instrument | ours | App. V; Fig. S11 |

**Table S30: Models on unseen drugs.** Folds, evaluation rows and drug sets as in Table S18; prior knowledge as in Tables S26 and S27.

| Model | Trained on | Evaluated on | Inputs | Implementation | Reported in |
|---|---|---|---|---|---|
| Zero-drug skeleton, drug mean (of the seen drugs), occupancy $k$-NN, kernel ridge on drug views (Table S50) | the seen drugs of each fold | the held drugs’ training rows | drug views, line effect, plate term from the fold’s NPS bridge | ours | Sec. Ext. 6.6; App. S.2 |
| Kronecker posterior (P.2) | seen drugs’ (drug, line) cells; hyper-parameters fixed from the development bench, whose choice drew $\text{gap}_w$ references from validation rows | the same | drug views, line effects, plate term | ours | Sec. Ext. 6.6; App. S.2 |
| V5k and V6 on the fold skeletons (P.1–P.3) | per fold, the seen drugs’ fit rows | the same | as V5 and V6, with the fold’s kernel-ridge or Kronecker skeleton | ours | App. S.2 |
| Dynamics model (P-TH-OOD) | per fold, seen drugs’ fit rows; checkpoints on seen drugs’ hold rows | simulated cells on the held drugs’ rows | $E_d$, kernel-ridge signature and skeleton, line one-hot, the unit’s DMSO cells | ours | Fig. S3; Sec. Ext. 6.7; App. R, T.3 |
| Dynamics model with an OU reference ($\kappa^2$ grid; $\kappa^2$ chosen out of fold; exploratory, post hoc) | as the dynamics model | the same | as the dynamics model | ours | App. T; Tables S70, S71 |
| Comparators without dynamics: shifted control cloud, static mean network, single-step map, drug-free unit offset | the same folds; the static network to its hold-out plateau; the offset from seen drugs’ fit rows | the same | as the dynamics model; the offset reads the unit’s residuals of seen drugs | ours | Fig. S3 |
| Permutation controls | the trained dynamics model | the same | embedding, or every drug input, deranged among held drugs | ours | Fig. S3 |
| Drug views and line context | the seen drugs of each fold | the held drugs’ training rows | drug views; line features of the drug’s targets | ours | Fig. S9 |
| ESM-2 (650M) target view | training drugs, leave-identity-out folds of the drug-view study | held identities | target embeddings | ours | App. V |

**Table S31: Models on the published benchmarks.** Data, folds and decisions as in Tables S23–S25; ledger imports from an external environment. GEARS was not run on these benchmarks (no GPU run was made; no registered decision compares with it; see the text above); CPA was run post hoc on W1 only and State post hoc on W2 only (2026-11-15). “Proximal Kronecker” here involves no plate correction (Table S50).

| Model | Trained on | Evaluated on | Inputs | Implementation | Reported in |
| --- | --- | --- | --- | --- | --- |
| No change, context mean, perturbation mean | the training contexts, lines or perturbations of each set | its test fold or keys | the training shifts; the held context’s or line’s controls | ours | Tables S66–S68 |
| Two-way additive (W2); additive (Norman pairs); linear (W3) | training rows | the same | training shifts; single-gene shifts for the additive model | ours; linear re-implemented after Ahlmann-Eltze et al. [2025] | Tables S67, S68 |
| Proximal Kronecker over contexts or genes, with shuffled-label controls | training rows; hyper-parameters by leave-one-training-context-out (W1), on the inner hold-out (W2) or on GEARS’ validation conditions per seed (W3) | the same | context or gene kernels from training data (GO and training responses for genes) | ours | Tables S66–S68, S64 |
| V5-ext (our model) | training rows; checkpoint on the inner hold-out; skeleton cross-fitted over training contexts (W1), in-sample two-way (W2) or a cross-fitted Kronecker prediction (W3) | the same | the context’s or line’s control cells; no plate | ours | Tables S66–S68, S64 |
| scGen 2.1.0 (W1 only, descriptive) | the fold’s non-test cells | the held context | the held context’s control cells | official code, tutorial settings | Tables S66, S64 |
| CPA 0.8.8 (W1 only, post hoc, descriptive) | the fold’s non-test cells; early stopping on a hold-out of the training contexts, counted from the end of the adversarial warm-up | the held context | the held context’s control cells, labelled as perturbed | official code, tutorial settings, Gaussian loss on the log-normalised files | Table S66 |
| State, arc-state 0.11.1 (W2 only, post hoc, descriptive) | from scratch on the fold’s training cells; `best.ckpt` by validation loss on the inner hold-out genes | the held line’s test genes | the held line’s control cells as control pool; shift = predicted perturbed minus predicted control mean | official code, Tahoe-bench settings, random basal mapping; a first run and a longer rerun | Table S67 |

**Table S32: Models on time courses** (exploratory, post hoc; public data, no seal). Data and splits as in Tables S21 and S22(a, f); arms keyed in Table S49.

| Model | Trained on | Evaluated on | Inputs | Implementation | Reported in |
| --- | --- | --- | --- | --- | --- |
| P-MX predictor SDE, network or push drift, OU reference | the fit-time trametinib cells of the kept lines, fit half (checkpoint on the other half) | the held-out time | the line’s DMSO cells; no plate | ours (release) | App. T.1; Table S72 |
| Learned-noise arms nd, lv, lvk, nl | as P-MX | the same | as P-MX | ours (release) | Table S72 |
| P-MX LOLO (leave lines out) | the other lines’ cells at every time | the held lines’ treated cells | the held lines’ DMSO cells; skeleton transferred by DMSO features | ours (release) | App. T.1 |
| sci-fate transition model, arms sf-F1 to sf-G2b | cells at the fit times | the held-out times | the labelled-RNA look-back state | ours (release) | App. T.2; Table S74 |

any of its expression values was read, but after the Tahoe results it tests were known. **Post hoc**: exploratory analyses, each written down before it ran but after the results that motivated it. There is no seventh tier: the published benchmarks carry the registration of their own addenda (decisions written before any model ran on them, test rows scored once; App. Table S64) and enter no row of Table S10. App. Tables S77–S79 list every prediction with its outcome; Table S76 lists every look at the sealed sets.

### D Data Set and Split Counts

This appendix gives the counts behind the data sets and splits of App. C: the cells, rows, units and pairs of each set, for the main paper's Secs. 3 and 4. The group counts of the Tahoe split are not printed: only an access-restricted split manifest holds them, and the build does not read it (Table S12).

**Table S33: Cells after the split rules** (the development bench). Source: ledger import[L] of the linear-pilot label counts.

| train | validation | test (sealed) | removed (earlier frozen test) |
| ---: | ---: | ---: | ---: |
| 730,116 | 87,445 | 86,992 | 311,203 |

Comparison bench: 817,561 cells; 1,751 scored validation rows (302 drugs). Neural models: 12,893 fit rows and 1,417 hold-out rows (both training). All plates ($H3'$): 1,037,127 cells; 1,055 drug wells (counted by the B1.1 run on the same plates; that $H3'$ reads the same well set is our inference); 39,698 fit rows in 698 units; Adagrasib 0.05 $\mu$M: 557 scored rows in 40 training lines, and 70 rows of 5 validation lines, which the release rerun leaves unscored because they are now sealed (the run of 2026-10-19, before the seal, had scored them as registered; App. V). The group split is applied to all of Tahoe; its group counts are held only by the split's access-restricted label file and are not printed.

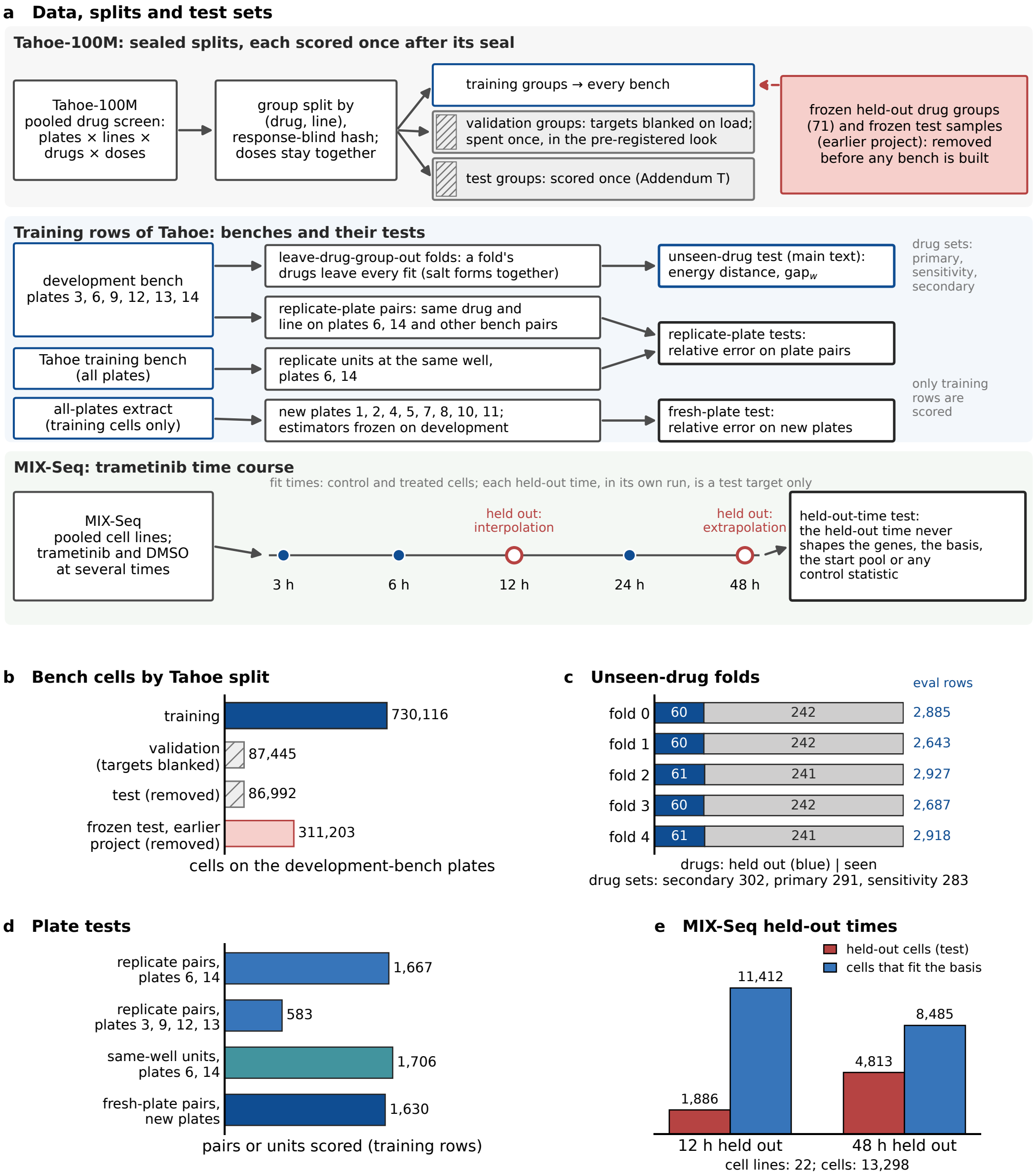


**Figure S6: Data, splits and test sets.** *Process.* (a) Tahoe-100M is split by (drug, line) group with a response-blind hash, every dose of a group on the same side. The validation and test groups are sealed, and the frozen held-out drug groups and test samples of an earlier project are removed before any bench is built. No bench holds test rows, every non-training target is set to missing, and every test is drawn inside the benches: the paper’s leave-drug-group-out folds (unseen drugs), replicate-plate pairs and same-well replicate units (replicate plates), and new plates on which estimators frozen on development are scored (fresh plates). MIX-Seq gives a trametinib time course in which a held-out time is a test target only. (b)–(e) Counts read from the build and run files: cells of the development-bench plates by Tahoe split; held-out and seen drugs and evaluation rows of each unseen-drug fold; pairs and units of the plate tests; held-out and basis cells of each held-out MIX-Seq time. *Result.* The sealed sets enter no number of Sec. Ext. 6.7; each unseen-drug fold holds out whole drug groups, and its evaluation rows are the held-out drugs’ training rows. *Notes.* After the seal (2026-10-21) the validation groups were looked at once (Table S60); before it they were scored in development, including, as registered, by the held-out-compound run of 2026-10-19 (App. V). The test groups were scored once, on 2026-10-22 (look ledger, Table S76). Drug sets of the unseen-drug folds: secondary = all evaluated drugs; primary = without the cross-fold near-twin drugs; sensitivity = primary without drugs that have a close seen analogue. Sources: build and run files (App. X) and the split record.

### E Relation to Proximal Causal Inference

This appendix explains why the main paper calls its transfer step an approximate causal correction rather than proximal causal inference (main paper, Sec. 2 and Sec. 3). It maps the screen onto the proximal framework, names the condition that fails, and lists the checks of Sec. 5.2 that measure how much the failure matters. App. F states the formal version and App. N a fuller graph.

**The reading.** Proximal causal inference recovers a causal effect when the confounder is not measured but stand-ins of it are [Miao et al., 2018, Shi et al., 2020, Tchetgen Tchetgen et al., 2024]: a *negative-control outcome*, which the confounder moves but the treatment cannot, and a *negative-control exposure*, which the confounder moves and which is related to the outcome only through it. Its central object is an outcome bridge, a function of the negative-control outcome that stands in for the confounder's contribution to the outcome and is fitted so that what remains of the outcome is unrelated to the negative-control exposure; bridges have been fitted by two-stage methods, kernels and networks [Mastouri et al., 2021, Xu et al., 2021, Cui et al., 2024]. Mapped onto the screen (Sec. Ext. 3.1), the confounder is the plate level $U$ with plate state $c_u$, the negative-control outcome is the unit's DMSO reading $W_u$ (the plate moves it, no drug reaches it), and the negative-control exposure is the instrument $Z_{u,-d}$, the median of the unit's other drug wells. The moment condition (S3) is the bridge equation, and with a linear bridge shared by all drugs its sample version is the 2SLS estimate (S5). Positivity fails by design (a drug dose meets essentially one plate), so a bridge for each drug is not identified, and identification borrows across drugs through the shared transfer (P4), the semiparametric route of App. N. Under (P0)–(P4) and (M1)–(M3) the reading is exact, and App. F states it formally.

**Why the reading is only approximate here.** A negative-control exposure must reach the outcome only through the confounder. $Z_{u,-d}$ is not a separate measurement: it is a deterministic function, the component-wise median, of the outcomes of the unit's other drug wells, so under (S1) $Z_{u,-d} = \Gamma c_u + \nu_{u,-d}$ with $\nu_{u,-d} = \mathrm{med}_{r'}(\tau_{d(r')l} + \varepsilon_{r'})$. Besides the plate state, the following paths link $Z$ to the row's outcome (Fig. S1). (a) The other drugs' effects $\tau_{d'l}$ are part of $Z$; where $\nu$ differs between plates, $Z$ carries plate-level signal that $W$ lacks, which with few plates need not average out and can bias $\hat{\Gamma}$. (b) The plate map places the other drugs as it places the row's drug, which opens $d \leftarrow p \rightarrow d' \rightarrow Z_{u,-d}$ in the pooled moments; if drugs of one class or strength share plates, $\nu$ is associated with the row's effect $\tau_{dl}$, a failure of (M2) and of the exclusion part of (P2). Neither path is excluded by design, so (P2) and (M2) hold at best approximately, and the proximal identification result does not apply as stated. We therefore read $\hat{\Gamma}$ as an estimate of a plate-level bias and measure how far the paths reach it: the level of $\nu$ and its across-plate difference on the plate pairs (App. L.2; Sec. Ext. 6.1), an instrument rebuilt without the row's drug class (App. M, Table S42), and a DMSO placebo (Table S41). The plate-pair truths do not pass through $Z$ and need none of these conditions.

**Names.** The registered runs and the frozen code name their estimators after the proximal reading (“linear proximal bridge”, “neural proximal bridge”, “proximal Kronecker model”, “kernel proximal moment loss”); these names appear in Part I and in generated tables of this supplement. They denote the plate-level bias estimators of Sec. Ext. 3.1 and losses built on them, not a separate method; the main paper renames them (“linear skeleton”, “Kronecker”; every renaming is listed in App. W.1).

### F Formal Statements

This appendix states formally what the plate correction of the main paper (Sec. 3) rests on. It gives when the transfer estimate $\hat{\Gamma}$ is consistent (Proposition S3, under the conditions (M1)–(M3) that the main paper cites), the identification theorem that motivates it, and the denoising results behind the sign rule (Proposition S1, stated in Sec. Ext. 3.2). Proofs are in App. I. The proximal conditions hold at best approximately here (App. E), so Theorem S4 motivates the estimator rather than certifying it. Notation: $B_l$ is the line's DMSO mean ($m_l$ in Sec. Ext. 3), $\mu_u$ the plate's shift of a drug well ($\Gamma c_u$ in (S1)), $\hat{P}_u$ the empirical law of the unit's training DMSO cells $\mathcal{W}_u$, and $Z_r$ (written $Z_{u,-d}$ in the main text: row $r$ of drug $d$ on unit $u$) the instrument of row $r$, the median over the other training drugs of the unit of $V^\top(Y_{r'} - B_l)$.

**Basis and noise model.** $Q = [V, V_\perp] \in \mathbb{R}^{G \times 50}$ holds the 20 bridge components $V$ (the top right singular vectors of the line-centred training outcomes $Y_r - B_{l(r)}$ over the basis rows $\mathcal{B}$ of Eq. (S24), DMSO rows included) and 30 of within-well DMSO variation; cell $i$ of line $l$ has state $z_i = Q^\top(\tilde{x}_i - B_l)$ ($\tilde{x}_i$ the log-normalised expression of cell $i$, App. W), decoded exactly by $\hat{x} = B_l + Qz$. In bridge coordinates the line-centred proxy is $w_u = V^\top(W_u - B_l) = c_u + e_u$. Its noise covariance has a between-well and a cell-sampling part, $\Sigma_u = f_u T_l + S_u/n_u$, from the unit's own DMSO data ($S_u$ the within-well cell covariance, $n_u$ the cells, $T_l$ the between-well covariance pooled within the line, $f_u = \sum_j (n_j/n_u)^2$ over the wells); the plate-state covariance $\Sigma_c$ is the cross-covariance of the unit's two DMSO well means, pooled within the line, which carries no noise because the two wells' noises are independent; random halves of cells share the between-well noise and overstate $\Sigma_c$ (App. A.3). A plate difference is the bridge applied to $\hat{c}_a - \hat{c}_b$. Only the cell term was pre-registered.

**Assumption S1.** (A1) $Y_r - B_l = \mu_u + \delta_{d,l} + \varepsilon_r$, with $\mu_u$ shared by the unit's drugs; (A2) the plate acts on the DMSO cells only through $\mu_u$; (A3) $\hat{P}_u \perp\!\!\!\perp (Z_r, d) \mid (\mu_u, l)$ (negative-control outcome); (A4) $\mathbb{E}[\varepsilon_r \mid \mu_u, Z_r, \hat{P}_u, d, l] = 0$ (negative-control exposure); (A5) drug assignment independent of $\mu_u$; (A6) some $h_0$ has $\mathbb{E}[h_0(\hat{P}_u) \mid \mu_u, l] = \mu_u$; (A7) completeness of $Z_r$ for $\mu_u$.

(A3) and (A4) are conditions (P1) and (P2) of Sec. Ext. 3.1, and (A7) is (P3). Table S34 maps every label of Part I, of this appendix and of the causal graph of App. N onto each other.

**Table S34: Crosswalk of assumption labels**: the conditions of Part I (Sec. Ext. 3.1), of which the main paper (Sec. 3) keeps (M1)–(M3) and (A), Assumption S1 of this appendix and the graph conditions of App. N. Where the text states a correspondence (above; App. N; the bracketed notes of (M1)–(M3) in Sec. Ext. 3.1) it is copied; the (P0), (P4), (M2), (M3) and (A) rows are our reading of the definitions. “—”: no counterpart with a label of its own.

| Part I (Sec. Ext. 3.1) | Assumption S1 (this appendix) | Graph conditions (App. N) |
| --- | --- | --- |
| (P0) latent exchangeability, up to position effects | (A1) and (A4) give its mean version: given $\mu_u$ the outcome error has mean zero whatever the drug | (G1) latent exchangeability |
| (P1) negative-control outcome | (A3) | (G3) NCO exclusion |
| (P2) negative-control exposure | (A4) | (G2) NCE exclusion |
| (P3) completeness | (A7) | (G4), the graph part only |
| (P4) a transfer shared by all drugs | (A1): $\mu_u$ is shared by the unit's drugs | — |
| (M1) instrument uncorrelated with the noises | moment form of (A3) and (A4) | — |
| (M2) instrument uncorrelated with the row's drug effect | (A8), the condition of the pooled drug effects (App. I) | — |
| (M3) $\mathrm{Cov}(w_u, Z_{u,-d})$ invertible | linear form of (A7), with $\Sigma_c$ of full rank | — |
| — | (A2) the plate reaches the DMSO cells only through $\mu_u$ | — |
| — | (A5) drug assignment independent of $\mu_u$ (next paragraph) | — |
| — | (A6) a bridge exists | — |
| — | — | (G0) selection ignorable given the latents |
| (A) of the main paper and of Sec. Ext. 3.1: plate state independent of the reading noise | no full counterpart: Assumption S1 conditions on $\mu_u$, while (A) serves the denoising step (Proposition S1); its drug-well noise part is the mean condition (A4) | — |

**Proposition S3** (consistency of the transfer estimate)**.** *Let the plates be independent, identically distributed draws, each holding finitely many fit rows with finite second moments, and let (M1)–(M3) of Sec. Ext. 3.1 and the shared transfer (P4) hold. Identical distribution is a simplification, since plate maps differ; a law of large numbers over independent plates suffices. Then* $\hat{\Gamma}$ *of Eq.* (S5) *(the main paper's Eq.* (5)*) converges in probability to* $\Gamma$ *as the number of plates grows. If (M2) fails but (M1) and (M3) hold, its limit is* $\Gamma + \mathbb{E}[\tilde{\tau}_{dl} \tilde{Z}_{u,-d}^\top]\, \mathbb{E}[\tilde{w}_u \tilde{Z}_{u,-d}^\top]^{-1}$*, the limit given in App. A.1.*

*Proof.* The moments of Eq. (S5) are averages over plates of per-plate sums. Rows of one plate share its state and enter one another's $Z$, so plates, not rows, are the independent units. By the law of large numbers over plates, the sample moments converge to $\mathbb{E}[\tilde{S}\tilde{Z}^\top]$ and $\mathbb{E}[\tilde{w}\tilde{Z}^\top]$. The derivation of Sec. Ext. 3.1 gives $\mathbb{E}[\tilde{S}\tilde{Z}^\top] = (\Gamma - I)\mathbb{E}[\tilde{w}\tilde{Z}^\top] + \mathbb{E}[\tilde{\tau}\tilde{Z}^\top]$ under (M1), and the last term vanishes under (M2). (M3) makes the limit of $\tilde{W}^\top \tilde{Z}/n$ invertible, and the continuous mapping theorem gives the result. The tildes centre at estimated line means; with a fixed set of lines these converge to the true means, so the centring does not change the limits. $\square$

**(A5) and the word “confounder”.** (A5) treats the plate state as a random effect with respect to the drug assignment: averaged over draws of the plate states, a naive drug contrast is unbiased, and its error is a variance rather than a bias. Every analysis in this paper conditions on the realised plates. Each drug meets essentially one draw of $c_u$ ((P4)), so given the realised plate map the plate term does not average out within a drug and acts as a fixed shift of that drug’s wells; the main text calls the plate a confounder in this conditional sense. Read unconditionally, the same estimator predicts a realised random effect, the mixed-model view of App. G.

**Theorem S4** (proximal identification)**.** *Under (A1)–(A7) let $(h, \delta')$ solve the bridge equation*

$$\mathbb{E}\big[Y_r - B_l - \delta'_{d,l} - h(\hat{P}_u) \,\big|\, Z_r, d, l\big] = 0 \tag{S15}$$

*with $\mathbb{E}[h \mid l] = 0$. Then (a) $\mathbb{E}[h(\hat{P}_u) \mid \mu_u, l] = \mu_u$ and $\delta' = \delta$; (b) $B_l + h(\hat{P}_u) + \delta_{d,l}$ is unbiased* given the plate state*; (c) with a bounded integrally strictly positive definite kernel on $(Z, d, l)$ the maximum-moment risk is zero iff* (S15) *holds [Zhang et al., 2023]; (d) for $h = \Gamma(W_u - B_l)$ the solution is the exactly identified 2SLS bridge; (e) $\Gamma = I$ holds iff the moment risk of $Y_r - W_u - \delta_{d,l}$ is zero.*

The theorem motivates rather than covers the fitted estimators (the neural bridge’s kernel is on $Z$ only; the predictors’ bridge adds a ridge toward $I$; pooled drug effects need a condition, (A8), that plausibly fails between Tahoe’s design components; App. I). Because $Z$ is built from the other drugs’ outcomes and the plate map also places those drugs, (A4) and (A8), that is (P2) and (M2), hold at best approximately on Tahoe (App. E), so part (b) is not claimed for the fitted $\hat{\Gamma}$. Without a proxy, unit fixed effects compare drugs only within a component of the drug–unit graph (Prop. S8, App. H.1); Tahoe’s training graph has the components of App. H.1, and across them only the proxy compares drugs. Part (b) is unbiasedness given $\mu_u$, which the predictor never sees; Proposition S1 is the step from it to prediction.

**Proposition S5** (cost of skipping denoising; reliability without targets)**.** *In the setting of Proposition S1: (a) the identified bridge used as a predictor, $\Gamma\Delta w$, has excess mean squared error $2\,\mathrm{tr}\big(\Gamma\Sigma_u(\Sigma_c + \Sigma_u)^{-1}\Sigma_u\Gamma^\top\big)$ over the best linear predictor, zero only without noise; DMSO subtraction ($\Delta w$ itself) has excess $\mathrm{tr}\big((I - \beta^*)S(I - \beta^*)^\top\big)$ over it, with $\beta^*$ the coefficient of the best linear predictor and $S = \mathrm{Var}(\Delta w)$, which is $(1 - \rho R)^2\mathbb{E}\|\Delta w\|^2$ in the scalar case: it errs twice, through $\Gamma \neq I$ and through the noise. (b) If each unit’s DMSO data split into halves with independent noise (the two wells; random halves of cells do not qualify), the halves’ contrasts have $\mathrm{Cov}(\Delta w^{(1)}, \Delta w^{(2)}) = 2\Sigma_c$, and their correlation $r$ gives $R = 2r/(1 + r)$ (the Spearman–Brown step, Spearman 1910, Brown 1910).*

**Proposition S6** (proxy ceiling and fusion)**.** *(i) Along a fixed direction $v$ no length beats $\min_\alpha \|\alpha v - \Delta y\|^2/\|\Delta y\|^2 = 1 - \cos^2(v, \Delta y)$, and no function of the proxies beats the Bayes risk $\mathbb{E}\|\Delta y - \mathbb{E}[\Delta y \mid w_a, w_b]\|^2$. (ii) Two unbiased estimates $\hat{g}_1, \hat{g}_2$ of $\Gamma(c_a - c_b)$ with uncorrelated errors of covariances $V_1, V_2 \succ 0$ fuse into $(V_1^{-1} + V_2^{-1})^{-1}(V_1^{-1}\hat{g}_1 + V_2^{-1}\hat{g}_2)$, whose error covariance $(V_1^{-1} + V_2^{-1})^{-1} \preceq V_k$ for $k = 1, 2$ (pair-varying weights: App. I).*

A larger network of the same proxy cannot pass (i); an estimate with another error source, such as fixed effects, can pass it through (ii), but only if the variances are right, which on the new plates they were not (Sec. Ext. 6.3).

**The metric.** With $\tilde{x}$ a gene vector centred across genes, Proposition S2 holds with $\epsilon_r = (\|\tilde{\hat{s}}_u\|/\|\tilde{p}_r\|)\,\mathrm{gap}_w(\hat{s}_u)$ and $|\epsilon_r| \leq 2\|\tilde{\hat{s}}_u\|/\|\tilde{p}_r\|$; the zero-sum statement is $\sum_{r \in u} \|\tilde{p}_r\|\epsilon_r = 0$ when each $\mathcal{O}(r)$ is all other scored rows of the unit.

**Corollary S7** (Systema’s reference keeps the plate)**.** *Under (A1), (A3)–(A6), centring targets at the perturbed-row centroid [Viñas Torné et al., 2026] leaves $\mu_u - \bar{\mu}_S$ in every target ($\bar{\mu}_S$: the mean plate shift over the perturbed rows), and a drug-blind prediction $B_l + h(\hat{P}_u)$ earns credit $\propto \mathbb{E}\|\mu_u - \bar{\mu}_S\|^2 > 0$; $\mathrm{gap}_w$’s same-plate reference cancels $\mu_u$.*

#### F.1 Denoising in general: Tweedie’s formula

Part (iii) of Proposition S1, in full. *Any prior:* if $e_u \sim N(0, \Sigma_u)$, the Bayes predictor of the plate-pair target is $\Gamma(\hat{c}_a - \hat{c}_b)$ with

$$\hat{c}_u = \mathbb{E}[c_u \mid w_u] = w_u + \Sigma_u \nabla_w \log \pi(w_u) \qquad \text{(Tweedie’s formula; } \pi \text{ the density of } w_u\text{),} \tag{S16}$$

and a Gaussian prior gives the matrix Wiener filter $\hat{c}_u = \Sigma_c(\Sigma_c + \Sigma_u)^{-1}w_u$, i.e. the denoised proxy (S6). The DMSO mean is a noisy ruler: it averages two wells, and well-to-well variation adds noise beyond cell sampling (reliability $\hat{R}_{\text{well}} = 0.683$–$0.694$ from split wells against $\hat{R} = 0.878$–$0.883$ from split cells; Sec. Ext. 6.1).

The instrument removes regression dilution from $\Gamma$; the predictor must put it back, the classical contrast between a structural slope and regression calibration [Fuller, 1987, Carroll et al., 2006]. Denoising is therefore a prediction step beyond identification. It needs no target: $\Sigma_u$ comes from the unit's own DMSO cells and, for the part between wells, from its line, and $\Sigma_c$ from the covariance of its two DMSO well means (Eq. (S12)). The pre-registered split into random halves of cells, with a Spearman–Brown step, overstated the reliability and was replaced before the freeze (App. A.3). Proposition S5 gives the cost of skipping the shrink. The score in (S16) can be fitted from DMSO data alone by a Gaussian (the Wiener filter), a kernel density (nonparametric empirical Bayes) or a network trained by denoising score matching [Vincent, 2011]; which works best with 300 units is an empirical question (Sec. Ext. 6.3).

**Derivation of** (S6)**, step by step.** (a) *Target.* A drug well on unit $u$ carries the plate term $g_u = \Gamma c_u$ of (S1). The predictor sees only the line-centred reading $w_u = W_u - m_l = c_u + e_u$, where $c_u$ and $e_u$ are uncorrelated, have mean zero within the line, and $\mathrm{Cov}(c_u) = \Sigma_c$, $\mathrm{Cov}(e_u) = \Sigma_u$. (b) *Best linear predictor (no Gaussian assumption).* For $\hat{c}_u = Aw_u$, the error $\mathbb{E}\|c_u - Aw_u\|^2$ is smallest when the residual is orthogonal to the reading:

$$\mathbb{E}\big[(c_u - Aw_u)w_u^\top\big] = 0 \iff \mathrm{Cov}(c_u, w_u) = A\,\mathrm{Var}(w_u) \iff \Sigma_c = A(\Sigma_c + \Sigma_u),$$

using $\mathrm{Cov}(c_u, c_u + e_u) = \Sigma_c$. Hence $A = \Sigma_c(\Sigma_c + \Sigma_u)^{-1}$. A fixed linear map keeps the orthogonality, so the best linear predictor of $g_u$ is $\Gamma\Sigma_c(\Sigma_c + \Sigma_u)^{-1}w_u$ (Prop. S1(ii)). (c) *Gaussian case: the posterior mean.* If $c_u$ and $e_u$ are Gaussian, $(c_u, w_u)$ is jointly Gaussian and this linear predictor is $\mathbb{E}[c_u \mid w_u]$. Tweedie's formula (S16) gives the same: $\pi = N(0, \Sigma_c + \Sigma_u)$, so $\nabla_w \log \pi(w) = -(\Sigma_c + \Sigma_u)^{-1}w$ and $w + \Sigma_u \nabla_w \log \pi(w) = \big[I - \Sigma_u(\Sigma_c + \Sigma_u)^{-1}\big]w = \Sigma_c(\Sigma_c + \Sigma_u)^{-1}w$. (d) *Scalar reading.* With $\Sigma_c = \sigma_c^2 I$ and $\Sigma_u = \sigma_u^2 I$, $\hat{c}_u = Rw_u$ with reliability $R = \sigma_c^2/(\sigma_c^2 + \sigma_u^2)$: the noisier the reading, the more it is pulled toward the line mean. In general the matrix does this per direction. DMSO subtraction sets both $\Gamma = I$ and $R = 1$. (e) *Why $\Gamma$ comes from the instrument, not from a regression.* Regressing the target on the noisy reading gives the attenuated slope $\Gamma\Sigma_c(\Sigma_c + \Sigma_u)^{-1}$, which mixes the transfer with the reliability; because $\Sigma_u$ differs between units, one fitted slope cannot shrink each unit by its own reliability. Under (M1)–(M3) and (P4), $Z_{u,-d}$ is uncorrelated with $e_u$ and with the row's own drug effect, so the two-stage least squares of (S5) is consistent for $\Gamma$ (Proposition S3); without (M2) it is biased by the instrument's drug signal (App. A.1). The shrinkage is then applied unit by unit. (f) *Plug-in.* $\hat{m}_l$ is the line's mean DMSO reading. $\hat{\Sigma}_u$ comes from the unit's own DMSO data: the variance between its two wells, pooled within the line, plus the covariance of its cells divided by their number. $\hat{\Sigma}_c$ comes from the cross-covariance of the two wells: with $W^{(a)} = m_l + c_u + e^{(a)}$ and $W^{(b)} = m_l + c_u + e^{(b)}$ and independent well noises, $\mathrm{Cov}(W^{(a)}, W^{(b)}) = \Sigma_c$. $\hat{\Gamma}$ is (S5). Substituting the estimates into (b) gives (S6); no drug-well target enters.

### G The Mixed-Model View: Same Predictor, Different Identification

This appendix asks whether a standard linear mixed model with random plate effects would give the same plate correction as the estimate of the main paper's Sec. 3, which takes $\Gamma$ from 2SLS and the reliability from the unit's DMSO wells. Both rest on nearly the same information. It also formalises explanations that the main paper leaves open (Sec. 6): a term shared only by a unit's DMSO wells ($\phi_u$), which overstates the reliability, and a term shared only by its drug wells, such as their plate position ($\psi_u$), which biases $\hat{\Gamma}$.

**Model.** Work in bridge coordinates, within one line, with every quantity centred at the line mean. For unit $u$ with DMSO wells $j \in \{1, 2\}$ and drug wells $r$ of drugs $d$,

$$W_{uj} = c_u + \phi_u + e_{uj}, \qquad Y_r = \tau_{dl} + \Gamma c_u + \psi_u + \varepsilon_r, \qquad Z_{u,-d} = \Lambda c_u + \Lambda_\psi \psi_u + \nu_{u,-d}, \tag{S17}$$

with $c_u, \phi_u, \psi_u, e_{uj}, \varepsilon_r, \nu_{u,-d}$ mean zero (all quantities line-centred) and mutually uncorrelated, $\mathrm{Cov}(c_u) = \Sigma_c$, $\mathrm{Cov}(\phi_u) = \Sigma_\phi$, $\mathrm{Cov}(\psi_u) = \Sigma_\psi$. Eq. (S1) is the case $\phi_u = \psi_u = 0$. The extra terms are the departures that matter: $\phi_u$ is shared by a unit's DMSO wells, absent from its drug wells and varies from plate to plate (a position offset that is the same on every plate is a line constant, absorbed by $m_l$); $\psi_u$ is shared by a unit's drug wells, and therefore by the instrument built from them, and absent from its DMSO wells. Here $\Lambda_\psi$ is the loading of $\psi_u$ on the instrument, and $\Sigma_\phi, \Sigma_\psi$ are the covariances of the two extra terms. The model adds exactly these two terms because they are the departures under which the instrument fit and a mixed-model fit learn different things (paragraphs below). Write $\bar{W}_u = (W_{u1} + W_{u2})/2$, $\bar{e}_u = (e_{u1} + e_{u2})/2$ and $\Sigma_u = \mathrm{Cov}(\bar{e}_u)$; statements below are about population moments (probability limits), not finite-sample means.

**The predictor from the reading.** With $\phi_u = \psi_u = 0$ and $(\Gamma, \Sigma_c, \Sigma_u)$ known, the best linear predictor of the plate term $\Gamma c_u$ from $\bar{W}_u$ solves $\mathbb{E}[(\Gamma c_u - A\bar{W}_u)\bar{W}_u^\top] = 0$, i.e. $\Gamma\Sigma_c = A(\Sigma_c + \Sigma_u)$, so $A = \Gamma\Sigma_c(\Sigma_c + \Sigma_u)^{-1}$: Eq. (S6). In a linear mixed model with $c_u$ random this is the predictor of the random effect from the DMSO reading alone [Robinson, 1991]; the full best linear unbiased predictor (BLUP) also conditions on the unit's other drug wells, which carry information on $c_u$ when drug effects are random.

**How a likelihood fit learns $\Gamma$.** A Gaussian restricted-maximum-likelihood (REML) fit of Eq. (S17) with $\phi_u = \psi_u = 0$ matches all second moments of a unit's data. *Fixed drug effects.* $\tau_{dl}$ is a free parameter for every (drug, line). For a drug on a single plate, $Y_r$ is matched exactly by $\tau_{dl}$ and carries no information on $\Gamma$; only drugs on several plates do, through contrasts of the same (drug, line) across plates, $Y_r - Y_{r'} = \Gamma(c_u - c_{u'}) + \varepsilon_r - \varepsilon_{r'}$, whose covariance with $\bar{W}_u - \bar{W}_{u'}$ is $2\Gamma\Sigma_c$ for independent units. *Random drug effects.* With $\tau_{dl}$ random, uncorrelated with $c_u$ (the analogue of (M2)) and across drugs, every drug contributes through two moments. With the DMSO wells, $\mathrm{Cov}(Y_r, \bar{W}_u) = \Gamma\Sigma_c$ and $\mathrm{Cov}(W_{u1}, W_{u2}) = \Sigma_c$ give

$$\Gamma_{\mathrm{DMSO}} = \mathrm{Cov}(Y_r, \bar{W}_u)\ \mathrm{Cov}(W_{u1}, W_{u2})^{-1},$$

in which the replicate DMSO well is the instrument for the reading. Between two drug wells $r \neq r'$ of the unit, $\mathrm{Cov}(Y_r, Y_{r'}) = \Gamma\Sigma_c\Gamma^\top$ and $\mathrm{Cov}(\bar{W}_u, Y_{r'}) = \Sigma_c\Gamma^\top$ give

$$\Gamma_{\mathrm{DD}} = \mathrm{Cov}(Y_r, Y_{r'})\ \mathrm{Cov}(\bar{W}_u, Y_{r'})^{-1},$$

the proximal moment with $Z = Y_{r'}$. Under the model both equal $\Gamma$, and REML pools them; since a unit has many drug wells and only its DMSO pair, the pooled estimate leans toward $\Gamma_{\mathrm{DD}}$. *Weighting.* Inverse-probability weighting of the drug by the plate needs $P(d \mid p) > 0$ for every plate; for most drugs it is zero on every plate but one, so the weighted contrast exists only within that plate, where it is DMSO subtraction.

**How the instrument learns $\Gamma$.** Sec. Ext. 3.1 derives $\Gamma = I + \mathrm{Cov}(S_r, Z_{u,-d})\,\mathrm{Cov}(\bar{W}_u, Z_{u,-d})^{-1}$ under (M1)–(M3) and (P4), with $S_r = Y_r - \bar{W}_u$. Because $Z_{u,-d}$ is a median of drug-well outcomes, this is the drug-well moment $\Gamma_{\mathrm{DD}}$ with the DMSO-pair moment left out; it uses every drug and needs no drug on a second plate.

**The two departures.** *A DMSO-only term* ($\phi_u \neq 0$, $\psi_u = 0$). Then $\mathrm{Cov}(W_{u1}, W_{u2}) = \Sigma_c + \Sigma_\phi$ while $\mathrm{Cov}(Y_r, \bar{W}_u) = \Gamma\Sigma_c$, so

$$\Gamma_{\mathrm{DMSO}} = \Gamma\,\Sigma_c(\Sigma_c + \Sigma_\phi)^{-1},$$

attenuated toward zero, while $\Gamma_{\mathrm{DD}} = \Gamma$ is unchanged. For the instrument, $S_r - (\Gamma - I)\bar{W}_u = \tau_{dl} + \varepsilon_r - \Gamma(\phi_u + \bar{e}_u)$, and $Z_{u,-d}$ is uncorrelated with every term on the right, so the moment condition still holds. The denoising step does share the problem: the split-well estimate of $\Sigma_c$ becomes $\Sigma_c + \Sigma_\phi$, and the reliability is overstated. *A drug-well-only term* ($\psi_u \neq 0$, $\phi_u = 0$). Now $S_r - (\Gamma - I)\bar{W}_u$ contains $\psi_u$, which the instrument also carries, so the instrument's estimand $\Gamma_{\mathrm{IV}} = I + \mathrm{Cov}(S_r, Z_{u,-d})\,\mathrm{Cov}(\bar{W}_u, Z_{u,-d})^{-1}$ becomes

$$\Gamma_{\mathrm{IV}} - I = (\Gamma - I) + \Sigma_\psi\Lambda_\psi^\top\left(\Sigma_c\Lambda^\top\right)^{-1}.$$

$\Gamma_{\mathrm{DMSO}}$ is unaffected, but $\mathrm{Cov}(Y_r, Y_{r'}) = \Gamma\Sigma_c\Gamma^\top + \Sigma_\psi$, so $\Gamma_{\mathrm{DD}}$ moves like $\Gamma_{\mathrm{IV}}$ (they coincide when $\Lambda = \Gamma$, $\Lambda_\psi = I$). Under either departure the misspecified REML fit matches neither moment exactly and settles between $\Gamma_{\mathrm{DMSO}}$ and $\Gamma_{\mathrm{DD}}$, near the latter when the unit has many drug wells.

**Reading.** The instrument fit and a random-effects mixed model rest on nearly the same information about $\Gamma$; the instrument fit drops the DMSO-pair moment and takes the reliability from the DMSO wells instead. For prediction alone, the plug-in $\Gamma_{\mathrm{DMSO}}\hat{R}$, with $\hat{R}$ the split-well reliability of Sec. Ext. 3.2, equals $\mathrm{Cov}(Y_r, \bar{W}_u)\,\mathrm{Var}(\bar{W}_u)^{-1}$, the regression slope on the reading, and is therefore the best linear predictor from the reading under both departures. Identify-then-denoise, $\hat{\Gamma}_{\mathrm{IV}}$ times the split-well shrink, is not: under $\phi_u$ its shrink is too weak, and under $\psi_u$ its $\hat{\Gamma}$ is off. The fitted scalar of the plate pairs is a one-number version of this slope, fitted to the plate-pair truths. On the new plates it tied identify-then-denoise under the registered summary. Under the ratio of summed errors (post hoc), both scalars erred less than identify-then-denoise by line, the fitted one also at the plate level (main paper, Sec. 5.1; App. A.3). What the separate estimates buy is auditability: $\Gamma$ and the reliability are estimated, and can be questioned, one at a time.

### H Further Theory

This appendix collects theory that no claim of the main paper depends on. Its first subsections, App. H.1 to App. H.4, concern the current models: what the plate design identifies without a stand-in, the separable variant and the Kronecker model of the main paper's Sec. 5.4, and the boundary losses. Later subsections add special cases and the skeleton's closed form, and others come from an earlier latent model, the variants V0–V3 of App. S, whose losses the predictor replaced. Each status line says whether the predictor uses a statement and what has tested it. Proofs are in App. I.

An earlier release reported numerical checks of the theory here: a randomised Ornstein–Uhlenbeck example of the duality and orthogonality losses ((S19), Prop. S16), bridge coefficients, selection and currents in two dimensions, the finite-time leak of a reversible drug, a Monte Carlo check of the selection formula (Theorem S21) and of the short-time expansion (Prop. S24). Their scripts belonged to the earlier code base or were lost (the randomised Ornstein–Uhlenbeck table); none of them is part of this pipeline, and no score file of theirs was imported as a ledger run, so their numbers are not reported. The statements they illustrate are proved in App. I and do not depend on them.

#### H.1 What a plate design identifies

**Proposition S8** (component glue)**.** *Let the bipartite drug–unit graph of the fitted rows have $n_C$ components. (a) Without a proxy (unit fixed effects), $a_d - a_{d'}$ is identified iff $d, d'$ share a component; $n_C - 1$ cross-component $K$-vectors are free. (b) With an identified proxy, unit residuals are noise and every cross-component constant is glued. (c) DMSO subtraction glues by treating DMSO as a drug of known effect zero, valid iff Thm. S4(e) holds.*

Tahoe's training graph splits into components: plates 3, 9, 12 and 13 and plates 6 and 14; across them only the proxy compares drugs (Sec. Ext. 3.1).

#### H.2 What the separable drift constrains

**Proposition S9** (separable generators)**.** *Let the separable drug-on drift be $s_r + f_0(z, t, \mathrm{ctx}_u) + f_1(z, t, d, l)$ and its drug-off drift $f_0$, with $f_1$ free of unit inputs, and let the drug-off flow return the unit's DMSO law. (i) The plate enters the drug effect only through the drug-off propagator, which the DMSO-null loss constrains, and through $c_u$, fixed by the bridge. (ii) Two such parameterisations with equal total drifts differ by fields, constant on the per-line design components, that preserve every DMSO law: no translations; for Gaussian laws, rotations. (iii) A single drift network has no such constraint.*

The separable variant of Sec. Ext. 4 is built on this constraint; it scored lower than our model as registered (Sec. Ext. 6.5).

#### H.3 The Kronecker model is the Gaussian-process limit of our model

After the bridge has removed the plate term, take an Ornstein–Uhlenbeck drift $f(z; d, l) = -K(z - m) + F_l + u(d, l)$ with $K$ shared and the drug a constant force $u(d, l)$ on $[0, \tau]$; the mean shift is $\Delta(d, l) = A_\tau u(d, l)$, $A_\tau = K^{-1}(I - e^{-\tau K})$, for every line. Put a Gaussian-process prior

$u \sim \mathcal{GP}(0, k_D \otimes k_L \otimes \Sigma_F)$ on the force and observe $\bar{y}_{dl} = \Delta(d, l) + e_{dl}$ on the observed (drug, line) entries $M$, $e_{dl} \sim N(0, \sigma^2 \Sigma_e)$.

**Theorem S10** (Kronecker kernel ridge = posterior mean of the model's force)**.** *If $\Sigma_e = c_e A_\tau \Sigma_F A_\tau^\top$ for a constant $c_e > 0$ (gene noise shaped like the signal), the posterior mean of $\Delta$ on the whole grid is, gene by gene, $\hat{F} = (K_D \otimes K_L)_{\cdot M} \left[ (K_D \otimes K_L)_{MM} + \lambda I \right]^{-1} \bar{y}_M$, with $K_D, K_L$ the Gram matrices of $k_D, k_L$ and $\lambda = \sigma^2 c_e$: the proximal Kronecker model of Section Ext. 4. The $cJ$ part of $k_D$ (its constant part, $J$ the all-ones kernel) gives a component identical for every drug; the rest is the drug part. The EM fill-in has $\hat{F}$ as its unique fixed point (Lemma S26).*

Special cases: App. H.7.

#### H.4 The boundary losses are weak-form Fokker–Planck conditions

Let $\mathcal{L}_t \varphi = f_t \cdot \nabla \varphi + \frac{1}{2} \sigma_t^2 \Delta \varphi$ be the generator of (S7), $\rho_t^\theta$ its law from the unit's DMSO cells $\rho_0$, $q_1^\theta = \rho_1^\theta$, and $p_1$ the law of the row's observed cells. If the drift is dissipative, $\langle z - z^*, f_t(z) \rangle \leq -a|z - z^*|^2 + b$ with $a > 0$, the law has Gaussian-type tails and Dynkin's formula holds for every $C^2$ test function of polynomial growth (Prop. S13; Meyn and Tweedie 1993).

**Observation S11** (terminal MMD = weak-form residual)**.** *Let $k$ be a bounded characteristic kernel with bounded derivatives up to order two and $\mathcal{H}$ its RKHS, and let $R_\theta(\varphi) = \mathbb{E}_{p_1} \varphi - \mathbb{E}_{\rho_0} \varphi - \int_0^1 \mathbb{E}_{\rho_t^\theta} [\mathcal{L}_t \varphi] \, \mathrm{d}t$ be the weak-form Fokker–Planck residual of the observed terminal law. For a dissipative drift, $\sup_{\|\varphi\|_{\mathcal{H}} \leq 1} |R_\theta(\varphi)| = \mathrm{MMD}_k(p_1, q_1^\theta)$, which is zero iff the SDE satisfies the weak-form Fokker–Planck equation against every test function in $\mathcal{H}$, iff $q_1^\theta = p_1$.*

The identity follows directly from Dynkin's formula and the dual form of the MMD; we state it as an observation, not a new theorem. It says that $\mathcal{L}_T$ is the Fokker–Planck loss the original latent model intended and $\mathcal{L}_c$ makes it valid (Lemma S18); the energy term of $\mathcal{L}_T$ is not covered.

#### H.5 Two losses of the original latent model that carry no information

An auxiliary loss is harmless only if the truth is one of its stationary points (Prop. S15). The original latent model's *duality* loss fails this—in a randomised OU model its minimiser does not depend on the true effect (Eq. (S19); see also Cor. S25)—and is replaced by $\mathcal{L}_m$; the *strong-form* Fokker–Planck residual of the original latent model is identically zero for every drift and is replaced by $\mathcal{L}_T$ (App. H.9).

#### H.6 Identification without completeness, and dissipativity

**Proposition S12** (without completeness)**.** *The solutions of (S15) form $h_0 + \mathcal{N}$ with $\mathcal{N} = \{g : \mathbb{E}[g(W, d) \mid Z, d, l] = 0\}$, and $\theta_d = \mathbb{E}[h(W, d)]$ (the drug's mean outcome) is identified iff $\mathbb{E}[g(W, d)] = 0$ on $\mathcal{N}$. For a bridge affine in a $K$-dimensional $W$ with a $K$-dimensional $Z$, $\mathcal{N}$ is trivial iff $\mathrm{Cov}(Z, W \mid line)$ has rank $k$.*

**Proposition S13** (dissipativity removes the surface terms)**.** *If $\langle z - z^*, f_t(z) \rangle \leq -a|z - z^*|^2 + b$ with $a > 0$ and bounded noise, then $\sup_t \mathbb{E} \exp(\varepsilon |\zeta_t - z^*|^2) < \infty$ for small $\varepsilon > 0$, and Dynkin's formula $\mathbb{E}_{\rho_1} \varphi - \mathbb{E}_{\rho_0} \varphi = \int_0^1 \mathbb{E}_{\rho_t} [\mathcal{L}_t \varphi] \, \mathrm{d}t$ holds for every $C^2$ function $\varphi$ of polynomial growth [Meyn and Tweedie, 1993].*

*Status:* used by Observation S11; the far-field penalty $\mathcal{L}_c$ encourages the condition, which was not verified after training.

#### H.7 Special cases of the Kronecker kernel

With $k_D = cJ + g_0 I$ and $k_L = cJ + b_0 I$ the kernel splits into grand mean, line effect, drug effect and interaction, each shrunk by its own factor: the two-way additive model is the limit of infinite main-effect and zero interaction variance, the drug mean is $k_L = J$, and a linear reading of scGen or CPA (a basal-state-independent latent shift) is $k_L = J$ with $\Gamma = I$. The linear skeleton of (S7), the Kronecker model and the neural SDE (S7) are thus nested: their differences isolate the kernel and the neural correction.

*Status:* definitional; the inner-split test B-T4 (Kronecker vs the linear skeleton on the unit-centred score) showed no clear difference.

#### H.8 The skeleton is the Ornstein–Uhlenbeck closed form

*Status: used as the drift skeleton (Sec. Ext. 3.1).*

In bridge coordinates, let the plate act as a persistent force $F_p$ on an Ornstein–Uhlenbeck (OU) process, $\mathrm{d}Z = [-K_d(Z - m_d) + F_p]\mathrm{d}t + \sqrt{2D}\,\mathrm{d}B$, read out as $X = Z + b_p + \varepsilon$, with the DMSO state $(K_0, m_0)$ stationary when the drug is added.

**Proposition S14** (closed form)**.** $\Gamma_d(\tau) = K_d^{-1}K_0 + e^{-\tau K_d}\big(I - K_d^{-1}K_0\big)$, *with* $\Gamma_d(0) = I$ *and* $\Gamma_d(\infty) = K_d^{-1}K_0$. *A pure readout offset gives* $\Gamma_d = I$; *if a share* $\pi$ *of a coordinate's plate variance is force and* $1 - \pi$ *offset, its coefficient is* $1 - \pi + \pi\Gamma_d$.

The mean shift of the drug well relative to its control is therefore affine in the control's plate deviation, which is (S7); the neural correction $f_\theta$ is what the OU family cannot express (state-dependent drift, non-Gaussian end points, dependence on the whole control population through $\mathrm{ctx}_u$).

#### H.9 Repairs to the original latent objective in detail

*Status: used to choose the losses of Sec. Ext. 4; checked numerically in an earlier code base, not reproduced here (App. H).*

The original latent model adds to its evidence bound a RieszNet head $\hat{\alpha}$ for the weighted average derivative effect $\theta = \mathbb{E}[w(T, Z_0)\,\partial_T \mathbb{E}(Y \mid T, Z_0)]$ [Chernozhukov et al., 2022] and a *duality* loss

$$\beta_\theta(T, z_0) = -\partial_T \log \rho_\tau^{(T)}(z_0 \mid z_0), \qquad \mathcal{L}_{\mathrm{dual}} = \mathbb{E}\big[(\hat{\alpha} - \beta_\theta)^2\big]. \tag{S18}$$

**Proposition S15** (Fisher consistency of an added loss)**.** *Let* $\theta^*$ *minimise the population main loss* $\mathcal{L}_0$ *with non-singular Hessian* $H$, *and let* $\mathcal{L}_{\mathrm{aux}}$ *be smooth. The minimiser of* $\mathcal{L}_0 + \lambda\mathcal{L}_{\mathrm{aux}}$ *is* $\theta_\lambda = \theta^* - \lambda H^{-1}\nabla\mathcal{L}_{\mathrm{aux}}(\theta^*) + O(\lambda^2)$, *so the fit stays consistent for small* $\lambda$ *iff* $\nabla\mathcal{L}_{\mathrm{aux}}(\theta^*) = 0$.

Let $T \sim N(0, 1)$ be independent of $Z_0 \sim N(0, v_0)$, so $\alpha_0 = T$, and $\mathrm{d}Z = -\kappa(Z - bT)\mathrm{d}t + \sigma\mathrm{d}B$ with true $b^*$. With $a = e^{-\kappa\tau}$, $c = 1 - a$, $s^2 = \sigma^2(1 - a^2)/(2\kappa)$ and $k = c^2/s^2$,

$$\mathcal{L}_{\mathrm{dual}}(b) = (1 - kb^2)^2 + k^2 v_0 b^2, \qquad \underset{b}{\arg\min}\, \mathcal{L}_{\mathrm{dual}} = \pm\sqrt{1/k - v_0/2}, \tag{S19}$$

which does not involve $b^*$: the dual loss has the same minimiser whatever the true $b^*$, so it cannot recover it.

**Proposition S16** (Orthogonality moment)**.** *Let* $\mu_\theta(T, z_0) = \mathbb{E}_\theta[Y \mid T, z_0]$ *and* $\theta_0$ *the true effect. Then* $\mathbb{E}[w\,\partial_T\mu_\theta] = \theta_0$ *iff* $\mathbb{E}[\alpha_0(Y - \mu_\theta)] = 0$.

**Proposition S17** (proximal doubly robust estimator)**.** *For a treatment bridge* $q$ *with* $\mathbb{E}[q(Z, T) \mid W, T] = \alpha^W(W, T)$, *the Riesz representer of* $\theta = \mathbb{E}[w\,\partial_T h(W, T)]$, *and any* $h_\theta$, $q$: $\mathbb{E}\big[w\,\partial_T h_\theta + q\,(Y - h_\theta)\big] - \theta = \mathbb{E}\big[(q - q_0)(h_0 - h_\theta)\big]$.

#### H.10 The far field

*Status:* $\mathcal{L}_c$ *and* $\mathcal{L}_0$ *are in the model; the identities below are not tested separately.*

**Assumption S2** (vanishing far field)**.** For every $t$ and every $\varphi$ of polynomial growth, $\lim_{R\to\infty} \oint_{|z|=R} (\varphi J + \rho D\nabla\varphi) \cdot n\,\mathrm{d}S = 0$, and no mass is created or destroyed ($J = f\rho - D\nabla\rho$).

**Lemma S18** (weak form with the surface term)**.** *For every* $\varphi$ *of polynomial growth,* $\frac{\mathrm{d}}{\mathrm{d}t}\mathbb{E}_{\rho_t}[\varphi] = \mathbb{E}_{\rho_t}[\mathcal{L}\varphi] - \lim_{R\to\infty} \oint_{|z|=R} (\varphi J + \rho D\nabla\varphi) \cdot n\,\mathrm{d}S$.

For cells assumed stationary (DMSO), the weak form with a vanishing surface term gives the *virial* identities

$$\mathbb{E}_{\rho_0}[f] = 0, \qquad \mathbb{E}_{\rho_0}\big[(Z - m)f^\top + f(Z - m)^\top\big] + 2D = 0, \tag{S20}$$

the nonlinear form of the Lyapunov equation $K\Sigma + \Sigma K^\top = 2D$. A density-preserving current passes both: snapshots constrain only the gradient part of $f$.

#### H.11 Fluctuation–response and currents

*Status: tested by the linear pilot only (H1, H2; Sec. Ext. 6.1); H1 not supported (App. Table S77).*

With $\Sigma_0$ the within-unit covariance of DMSO cells after sequencing noise is removed (binomial UMI thinning, Neufeld et al. 2024), the *antisymmetric share* of a bridge coefficient is

$$\alpha_d^{\mathrm{as}} = \left\| \tfrac{1}{2}(\Gamma_d \Sigma_0 - \Sigma_0 \Gamma_d^\top) \right\|_F / \|\Gamma_d \Sigma_0\|_F \in [0, 1]. \tag{S21}$$

**Proposition S19** (exact for reversible nonlinear dynamics)**.** *Let $\mathrm{d}Z = (-D\nabla\Phi(Z) + F)\mathrm{d}t + \sqrt{2D}\,\mathrm{d}B$ with constant $D$ and confining $\Phi$. The stationary law is $\rho_F \propto \exp(-\Phi(z) + \langle D^{-1}F, z\rangle)$ and $\partial \mathbb{E}_F[Z]/\partial F = \mathrm{Cov}_F(Z) D^{-1}$. If the control and drug states are both reversible with the same $D$, then $\Gamma_d = \Sigma_d \Sigma_0^{-1}$ exactly and $\Gamma_d \Sigma_0 = \Sigma_d$ is symmetric, for every potential.*

**Proposition S20** (proximal Onsager relation)**.** *In the OU model with a reversible control ($K_0 D = D K_0^\top$, so $\Sigma_0 = K_0^{-1} D$), at $\tau \to \infty$: $\Gamma_d \Sigma_0 = K_d^{-1} D$, and $\Gamma_d \Sigma_0$ is symmetric $\iff K_d D = D K_d^\top \iff \Gamma_d = \Sigma_d \Sigma_0^{-1}$.*

With $K_0 = D = I$ and $K_d = I + J_d$ for an antisymmetric $J_d \neq 0$ (a current), the drug state's covariance stays $I$, while $\Gamma_d = K_d^{-1}$ is not symmetric, so its antisymmetric share is positive: a current invisible in single-cell covariances is visible in the bridge. At finite $\tau$ a reversible drug also has a non-zero antisymmetric share, which vanishes as $\tau \to \infty$.

#### H.12 When mass leaves: selection masquerades as drift

*Status: untested; needs the uncapped cell counts, which the capped extraction discards.*

Let $n_t(z)$ be the number density of cells with net growth rate $g(z, t)$ and $M(t) = \int n_t$; sequencing sees only $\rho_t = n_t / M(t)$, with $\partial_t n = -\nabla \cdot (fn - D\nabla n) + g\,n$.

**Theorem S21** (a continuous Price equation)**.** *If all gains and losses are carried by $g$, then $\frac{\mathrm{d}}{\mathrm{d}t} \log M = \mathbb{E}_{\rho_t}[g]$ and $\frac{\mathrm{d}}{\mathrm{d}t} \mathbb{E}_{\rho_t}[\varphi] = \mathbb{E}_{\rho_t}[\mathcal{L}\varphi] + \mathrm{Cov}_{\rho_t}(\varphi, g)$.*

*Proof.* $\dot{M} = \int gn$ because the transport term integrates to zero; and $\frac{\mathrm{d}}{\mathrm{d}t} \int \varphi n / M = \frac{1}{M} \int \varphi\, \partial_t n - \frac{\dot{M}}{M^2} \int \varphi n$, with Lemma S18 for the transport term. □

**Proposition S22** (selection and drift are indistinguishable in snapshots)**.** *Let $n_0$ be Gaussian, $f(z) = -K(z - \mu) + F$ and $g(z) = g_0 + b^\top z - \frac{1}{2} z^\top A z$ with $A \succeq 0$. Then $\rho_t$ stays Gaussian with*

$$\dot{m} = -K(m - \mu) + F + \Sigma(b - Am), \qquad \dot{\Sigma} = -K\Sigma - \Sigma K^\top + 2D - \Sigma A \Sigma, \tag{S22}$$

*and the mass-conserving OU process with drift $f'_t(z) = -(K + \frac{1}{2}\Sigma_t A)(z - m_t) + \dot{m}_t$ has the same marginals for all $t$.*

**Proposition S23** (selection lowers the bridge coefficient and can fake a current)**.** *In the OU model, let the drug state carry selection curvature $A_d$ (none for DMSO). At stationarity of the survivors $\Gamma_d = (K_d + \Sigma_d A_d)^{-1} K_0$, where $K_d \Sigma_d + \Sigma_d K_d^\top + \Sigma_d A_d \Sigma_d = 2D$. (i) Selection shrinks $\Gamma_d$ with no change in the dynamics. (ii) For reversible $K_d$, $\Gamma_d \Sigma_0$ is symmetric only if $\Sigma_d A_d D = D A_d \Sigma_d$.*

Losses that keep this factor are the selection-aware virial identity $\mathbb{E}_{\rho_0}[f_\theta] + \mathrm{Cov}_{\rho_0}(Z, g_\theta) = 0$ and a mass balance $\sum_r \left( \log \frac{N_r}{N_{u,\mathrm{DMSO}}} - \int_0^\tau (\mathbb{E}_{\rho_t}[g_{\theta,d}] - \mathbb{E}_{\rho_t}[g_{\theta,0}]) \mathrm{d}t \right)^2$ on the recovered cell counts $N_r$.

#### H.13 Infinitesimal time

*Status: explains why the duality loss was dropped; not used otherwise.*

**Proposition S24** (short-time return density)**.** *For constant $D_T$ and smooth $f_T$, as $\tau \to 0$ [Onsager and Machlup, 1953, Dürr and Bach, 1978],*

$$\log \rho_\tau^{(T)}(z_0 \mid z_0) = -\tfrac{k}{2} \log(4\pi\tau) - \tfrac{1}{2} \log\det D_T - \tau \left[ \tfrac{1}{4} f_T^\top D_T^{-1} f_T + \tfrac{1}{2} \nabla \cdot f_T \right](z_0) + O(\tau^2). \tag{S23}$$

**Corollary S25** (what the duality sees)**.** *$\beta_\theta = \frac{1}{2} \partial_T \log\det D_T + \tau\, \partial_T \left[ \frac{1}{4} f_T^\top D_T^{-1} f_T + \frac{1}{2} \nabla \cdot f_T \right](z_0) + O(\tau^2)$: with drug-independent noise $\beta \to 0$; and for a drug that translates a cell at a control fixed point, $\beta$ depends on the translation $c_T$ only through $\|c_T\|^2_{D^{-1}}$, so it cannot tell a drug that raises a programme from one that lowers it.*

### I Proofs

This appendix proves the statements of Part I and of Apps. F and H that are not proved where they are stated. The proof that the main paper cites, that of Proposition S1 with the sign rule (iv) and the bound on any gain over subtraction (Sec. 4 of the main paper; Eqs. (S10) and (S11) of App. A.1), is in the paragraphs on Proposition S1. The first paragraphs concern the losses of the earlier latent model.

**Proposition S15.** Apply the implicit function theorem to $\nabla\mathcal{L}_0(\theta) + \lambda\nabla\mathcal{L}_{\mathrm{aux}}(\theta) = 0$ at $\lambda = 0$: $\mathrm{d}\theta_\lambda/\mathrm{d}\lambda|_0 = -H^{-1}\nabla\mathcal{L}_{\mathrm{aux}}(\theta^*)$. The bias is of order $\lambda$ and does not shrink with the sample size. $\square$

**The OU duality minimiser** (S19)**.** The OU solution gives $Z_\tau \mid z_0, T \sim N(az_0 + cbT, s^2)$. At $z = z_0$, $\log\rho = -c^2(z_0 - bT)^2/(2s^2) + \mathrm{const}$, so $\beta = -\partial_T \log\rho = (c^2b/s^2)(bT - z_0)$. With $\alpha_0 = T$, $\alpha_0 - \beta = (1 - kb^2)T + kbz_0$; taking expectations with $T \perp\!\!\!\perp Z_0$, $\mathbb{E}T^2 = 1$ and $\mathbb{E}Z_0^2 = v_0$ gives $\mathcal{L}_{\mathrm{dual}} = (1 - kb^2)^2 + k^2v_0b^2$, minimised over $x = b^2$ at $x = 1/k - v_0/2$. Evaluating $\beta$ at the observed end state instead, $Z_\tau - az_0 = cb^*T + \varepsilon$, gives $\alpha_0 - \beta = (1 + kb(b^* - b))T + (cb/s^2)\varepsilon$ and $\mathcal{L} = (1 + kb(b^* - b))^2 + kb^2$, still minimised away from $b^*$. $\square$

**Proposition S16.** The Riesz representation gives $\mathbb{E}[w\,\partial_T g] = \mathbb{E}[\alpha_0 g]$ for every $g(T, Z_0)$. With $g = \mu_\theta$, $\mathbb{E}[w\,\partial_T\mu_\theta] = \mathbb{E}[\alpha_0 Y] - \mathbb{E}[\alpha_0(Y - \mu_\theta)]$, and $\mathbb{E}[\alpha_0 Y] = \mathbb{E}[\alpha_0\mu_0] = \mathbb{E}[w\,\partial_T\mu_0] = \theta_0$. $\square$

**The Fokker–Planck residual is a tautology.** With constant diagonal $D$, the residual in the original (pre-proximal) latent model is $\mathcal{R}_{\mathrm{FP}} = \partial_t \log\rho + \nabla\cdot f + f\cdot s - \sum_i d_i(\partial_i s_i + s_i^2)$. Computing $\partial_t \log\rho$ from the probability flow $\tilde{f} = f - Ds$ gives $-\nabla\cdot\tilde{f} - \tilde{f}\cdot s = -\nabla\cdot f + \sum_i d_i\partial_i s_i - f\cdot s + \sum_i d_i s_i^2$; adding the remaining terms cancels every term, for every $f$. $\square$

**Proposition S12.** Two solutions differ by an element of $\mathcal{N}$, and $\theta_d$ changes by $\mathbb{E}[g(W, d)]$. For an affine bridge $h = \alpha + \Gamma W$, $\mathbb{E}[(\alpha + \Gamma W) \mid Z] = 0$ for all $Z$ forces $\Gamma\,\mathrm{Cov}(W, Z) = 0$, which has only the zero solution when $\mathrm{Cov}(Z, W)$ has rank $K$. $\square$

**Observation S11.** Functions in $\mathcal{H}$ are $C^2$ and bounded with bounded derivatives, so Proposition S13 gives $\int_0^1 \mathbb{E}_{\rho_t^\theta}[\mathcal{L}_t\varphi]\,\mathrm{d}t = \mathbb{E}_{q_1^\theta}\varphi - \mathbb{E}_{\rho_0}\varphi$, hence $R_\theta(\varphi) = \mathbb{E}_{p_1}\varphi - \mathbb{E}_{q_1^\theta}\varphi$. The supremum of $|\mathbb{E}_p\varphi - \mathbb{E}_q\varphi|$ over the unit ball is the MMD [Gretton et al., 2012], which vanishes iff $p = q$ for a characteristic kernel. $\square$

**Theorem S4.** (a) By (A1) and (A4), $\mathbb{E}[Y_r - B_l - \delta_{d,l} \mid \mu_u, Z_r, d, l] = \mu_u$, and by (A3) $\mathbb{E}[h(\hat{P}_u) \mid \mu_u, Z_r, d, l] = \mathbb{E}[h(\hat{P}_u) \mid \mu_u, l] =: m_h(\mu_u)$. Iterating expectations over $\mu_u$ given $(Z_r, d, l)$, a solution of (S15) satisfies $\mathbb{E}[\mu_u + \delta_{d,l} - \delta'_{d,l} - m_h(\mu_u) \mid Z_r, d, l] = 0$, so (A7) gives $\mu_u - m_h(\mu_u) = \delta'_{d,l} - \delta_{d,l}$ a.s.; averaging within the line with $\mathbb{E}[\mu_u \mid l] = \mathbb{E}[h \mid l] = 0$ makes both sides zero. (A6) gives existence. (b) Take expectations of $Y_r = B_l + \mu_u + \delta_{d,l} + \varepsilon_r$ and $B_l + h + \delta$ given $(\mu_u, d, l)$. (c) For independent copies, $\mathbb{E}[e^\top e' k_V(V, V')] = \iint \psi(v)^\top\psi(v')k_V(v, v')\,\mathrm{d}P_V\mathrm{d}P_V$ with $\psi(v) = \mathbb{E}[e \mid V = v]$; this is the squared RKHS norm of the embedding of the signed vector measure $\psi\,\mathrm{d}P_V$, zero iff $\psi = 0$ a.s. for an integrally strictly positive definite kernel [Zhang et al., 2023]; a product of a Gaussian kernel on $Z$ and a strictly positive definite matrix on $(d, l)$ is such a kernel. Consistency of the U-statistic minimiser over a compact class with a realisable zero follows from the uniform law of large numbers for U-statistics (M-estimation, Newey and McFadden 1994). (d) With $h = \Gamma(W - B)$, (A6) reads $\mathbb{E}[W - B \mid \mu, l] = \Gamma^{-1}\mu$, and (S15) implies $\Gamma\Sigma_{WZ} = \Sigma_{Y-B-\delta,Z}$ (within-line covariances), the exactly identified IV equation, unique iff $\Sigma_{WZ}$ is nonsingular; with the linear kernel the moment risk is $\|\Sigma_{e,Z}\|_F^2$. (e) Under $H_0$, $h_0 = W - B$ is a valid bridge, so $e^{(0)}$ satisfies (S15) and its risk is zero; conversely a zero risk makes $W - B$ a solution, and (a) gives $\mathbb{E}[W - B \mid \mu, l] = \mu$. The kernel conditional-moment test of Muandet et al. [2020] on $e^{(0)}$ is consistent against every alternative. The pooled moments of the code ($\delta = a_d + \beta_l$ with drug effects in the residual) additionally need (A8): the co-plated drugs' part of $Z$ carries no information on the row's drug given $(\mu_u, l)$; Tahoe's components (plates 3, 9, 12 and 13 and plates 6 and 14) have disjoint drug libraries, so (A8) plausibly fails between them, which motivates the (line, component) centring. $\square$

#### Propositions S1 (shrink before the transfer) and S5: notation and hypotheses.

| Symbol | Meaning |
| --- | --- |
| $a, b$ | the two units of a plate pair: one line, one drug dose, two plates |
| $c_a, c_b$; $e_a, e_b$ | plate states; noise of the line-centred DMSO readings |
| $w_a = c_a + e_a$, $w_b = c_b + e_b$ | the readings |
| $\Delta c,\ \Delta e,\ \Delta w$ | $c_a - c_b$, $e_a - e_b$, $w_a - w_b = \Delta c + \Delta e$ |
| $\xi$ | $\varepsilon_{r_a} - \varepsilon_{r_b}$, the noise of the pair's drug wells |
| $\Delta y$ | $Y_{r_a} - Y_{r_b} = \Gamma\Delta c + \xi$, the plate-pair truth $D$ in bridge coordinates |
| $\Sigma_c,\ \Sigma_u,\ T$ | $\mathrm{Cov}(c_a) = \mathrm{Cov}(c_b)$; $\mathrm{Cov}(e_a) = \mathrm{Cov}(e_b)$; $\mathrm{Cov}(\varepsilon_{r_a}) = \mathrm{Cov}(\varepsilon_{r_b})$ |
| $S$; $R$ | $\mathrm{Cov}(\Delta w)$; the trace reliability $\mathrm{tr}\,\Sigma_c / \mathrm{tr}(\Sigma_c + \Sigma_u)$ |
| $\beta^*$; $\kappa^*$ | best linear coefficient (a matrix) and best scalar coefficient of $\Delta y$ on $\Delta w$ |
| $\pi$; $\phi_\Sigma$; $G$ | density of a reading; density of $N(0, \Sigma)$; law of a plate state |

Hypotheses: (U) $c_a, c_b, e_a, e_b, \xi$ have mean zero and are mutually uncorrelated, with the covariances above; (IV) $\mathrm{Cov}(Z, e_a) = \mathrm{Cov}(Z, e_b) = \mathrm{Cov}(Z, \xi) = 0$ and $\mathrm{Cov}(\Delta c, Z)$ square and invertible; (A) of Sec. Ext. 3.1: $c \perp\!\!\!\perp e$ within a unit, $(c_a, e_a) \perp\!\!\!\perp (c_b, e_b)$ and $\xi \perp\!\!\!\perp (c_a, c_b, e_a, e_b)$, which implies (U). Second moments used below:

$$
\begin{aligned}
\mathrm{Cov}(\Delta c) &= \Sigma_c + \Sigma_c - \mathrm{Cov}(c_a, c_b) - \mathrm{Cov}(c_b, c_a) = 2\Sigma_c && \text{by (U): } \mathrm{Cov}(c_a, c_b) = 0 \\
\mathrm{Cov}(\Delta e) &= 2\Sigma_u && \text{likewise} \\
S = \mathrm{Cov}(\Delta w) &= \mathrm{Cov}(\Delta c) + \mathrm{Cov}(\Delta e) = 2(\Sigma_c + \Sigma_u) && \text{by (U): } \mathrm{Cov}(\Delta c, \Delta e) = 0 \\
\mathrm{Cov}(\Delta y, \Delta w) &= \Gamma\,\mathrm{Cov}(\Delta c) = 2\Gamma\Sigma_c && \text{by (U): } \xi \text{ and } \Delta e \text{ uncorrelated with the rest} \\
\mathbb{E}\|\Delta w\|^2 &= \mathrm{tr}\,S = 2\,\mathrm{tr}(\Sigma_c + \Sigma_u) && \text{means zero} \\
\mathbb{E}\langle \Delta y, \Delta w \rangle &= \mathrm{tr}\,\mathrm{Cov}(\Delta y, \Delta w) = 2\,\mathrm{tr}(\Gamma\Sigma_c) && \text{means zero.}
\end{aligned}
$$

##### (i) Identification.

$$
\begin{aligned}
\mathrm{Cov}(\Delta y, Z) &= \Gamma\,\mathrm{Cov}(\Delta c, Z) + \mathrm{Cov}(\xi, Z) = \Gamma\,\mathrm{Cov}(\Delta c, Z) && \text{by (IV)} \\
\mathrm{Cov}(\Delta w, Z) &= \mathrm{Cov}(\Delta c, Z) + \mathrm{Cov}(\Delta e, Z) = \mathrm{Cov}(\Delta c, Z) && \text{by (IV)} \\
\mathrm{Cov}(\Delta y, Z)\ \mathrm{Cov}(\Delta w, Z)^{-1} &= \Gamma\ \mathrm{Cov}(\Delta c, Z)\ \mathrm{Cov}(\Delta c, Z)^{-1} = \Gamma && \mathrm{Cov}(\Delta c, Z) \text{ invertible.}
\end{aligned}
$$

No step uses $\Sigma_u$, and none uses (M2): $\tau_{dl}$ cancels in $\Delta y$. The row estimator (S5) keeps $\tau_{dl}$ in its moment, so it needs (M2) and (P4) (Sec. Ext. 3.1) [Fuller, 1987].

##### (ii) Best linear predictor.

$$
\begin{aligned}
\beta^* &= \arg\min_{\beta} \mathbb{E}\|\Delta y - \beta\Delta w\|^2 \iff \mathbb{E}\big[(\Delta y - \beta^*\Delta w)\Delta w^\top\big] = 0 && \text{normal equations} \\
\beta^* S &= \mathrm{Cov}(\Delta y, \Delta w) && \text{means zero} \\
\beta^* &= 2\Gamma\Sigma_c \big(2(\Sigma_c + \Sigma_u)\big)^{-1} = \Gamma\Sigma_c(\Sigma_c + \Sigma_u)^{-1} && \text{second moments above; } \Sigma_c + \Sigma_u \text{ invertible.}
\end{aligned}
$$

**(iii) General prior (Tweedie).** With $e \sim N(0, \Sigma_u)$, $c \sim G$ and $w = c + e$:

$$
\begin{aligned}
\pi(w) &= \int \phi_{\Sigma_u}(w - c)\, G(\mathrm{d}c) && \text{by (A): } e \perp\!\!\!\perp c \\
\nabla\pi(w) &= \int \Sigma_u^{-1}(c - w)\, \phi_{\Sigma_u}(w - c)\, G(\mathrm{d}c) && \nabla_w \phi_\Sigma(w - c) = -\Sigma^{-1}(w - c)\, \phi_\Sigma(w - c) \\
\Sigma_u \nabla \log \pi(w) &= \frac{\int c\, \phi_{\Sigma_u}(w - c)\, G(\mathrm{d}c)}{\pi(w)} - w = \mathbb{E}[c \mid w] - w \\
& && \text{Bayes: } p(c \mid w) \propto \phi_{\Sigma_u}(w - c)\, G(\mathrm{d}c) \\
\mathbb{E}[c \mid w] &= w - \Sigma_u(\Sigma_c + \Sigma_u)^{-1} w = \Sigma_c(\Sigma_c + \Sigma_u)^{-1} w \\
& && \text{if } G = N(0, \Sigma_c)\text{, so } \pi = N(0, \Sigma_c + \Sigma_u) \\
\mathbb{E}[\Delta y \mid w_a, w_b] &= \Gamma\big(\mathbb{E}[c_a \mid w_a, w_b] - \mathbb{E}[c_b \mid w_a, w_b]\big) + \mathbb{E}[\xi \mid w_a, w_b] && \text{linearity} \\
&= \Gamma\big(\mathbb{E}[c_a \mid w_a] - \mathbb{E}[c_b \mid w_b]\big) && \text{by (A): } (c_a, w_a) \perp\!\!\!\perp (c_b, w_b),\ \xi \perp\!\!\!\perp (w_a, w_b),\ \mathbb{E}\xi = 0.
\end{aligned}
$$

The third line is Tweedie's formula [Robbins, 1956, Efron, 2011]; the Gaussian case is the matrix Wiener filter of Eq. (S6) before $\hat{\Gamma}$.

**Best scalar, $\kappa^*$ and (iv) subtraction against no correction.** For every scalar $\kappa$ and any joint law with finite second moments and $\mathbb{E}\|\Delta w\|^2 > 0$, with $\kappa^* = \mathbb{E}\langle \Delta y, \Delta w\rangle / \mathbb{E}\|\Delta w\|^2$:

$$
\begin{aligned}
\mathbb{E}\|\Delta y - \kappa\Delta w\|^2 &= \mathbb{E}\big\|(\Delta y - \kappa^*\Delta w) + (\kappa^* - \kappa)\Delta w\big\|^2 \\
&= \mathbb{E}\|\Delta y - \kappa^*\Delta w\|^2 + 2(\kappa^* - \kappa)\,\mathbb{E}\langle \Delta y - \kappa^*\Delta w, \Delta w\rangle \\
&\quad + (\kappa - \kappa^*)^2\,\mathbb{E}\|\Delta w\|^2 \\
&= \mathbb{E}\|\Delta y - \kappa^*\Delta w\|^2 + (\kappa - \kappa^*)^2\,\mathbb{E}\|\Delta w\|^2 \\
&\qquad\qquad \mathbb{E}\langle \Delta y, \Delta w\rangle = \kappa^*\mathbb{E}\|\Delta w\|^2 \\
\kappa^* &= \frac{2\,\mathrm{tr}(\Gamma\Sigma_c)}{2\,\mathrm{tr}(\Sigma_c + \Sigma_u)} = \frac{\mathrm{tr}(\Gamma\Sigma_c)}{\mathrm{tr}(\Sigma_c + \Sigma_u)} \overset{\Gamma=\rho I}{=} \rho R \\
&\qquad\qquad \text{second moments above; any shape of } \Sigma_c, \Sigma_u \\
\mathbb{E}\|\Delta y\|^2 - \mathbb{E}\|\Delta y - \Delta w\|^2 &= \big[\kappa^{*2} - (1 - \kappa^*)^2\big]\mathbb{E}\|\Delta w\|^2 = (2\kappa^* - 1)\,\mathbb{E}\|\Delta w\|^2 \\
&\qquad\qquad \text{decomposition at } \kappa = 0 \text{ and } \kappa = 1 \\
\text{subtraction errs less} &\iff \kappa^* > \tfrac{1}{2} \overset{\Gamma=\rho I}{\iff} 2\rho\,\mathrm{tr}\,\Sigma_c > \mathrm{tr}\,\Sigma_c + \mathrm{tr}\,\Sigma_u \\
&\iff \frac{\mathrm{tr}\,\Sigma_u}{\mathrm{tr}\,\Sigma_c} = \frac{1}{R} - 1 < 2\rho - 1.
\end{aligned}
$$

With isotropic covariances $\mathrm{tr}\,\Sigma_u / \mathrm{tr}\,\Sigma_c = \sigma_u^2/\sigma_c^2$. The decomposition at $\kappa = 1$ gives the gain of the best scalar over subtraction, $(1 - \kappa^*)^2\mathbb{E}\|\Delta w\|^2$, which is $(1 - \rho R)^2\mathbb{E}\|\Delta w\|^2$ for $\Gamma = \rho I$ (the scalar plug-in of Sec. Ext. 6.4).

**Bound on any gain over subtraction** (Sec. Ext. 6.4). For a predictor $f = f(w_a, w_b)$ with $\mathbb{E}\|f\|^2 < \infty$:

$$
\begin{aligned}
\mathbb{E}\|\Delta y - f\|^2 &= \mathbb{E}\|\Gamma\Delta c - f + \xi\|^2 \qquad\qquad \Delta y = \Gamma\Delta c + \xi \\
&= \mathbb{E}\|\Gamma\Delta c - f\|^2 - 2\,\mathbb{E}\langle \xi, f\rangle + \mathbb{E}\|\xi\|^2 \qquad \text{by (U): } \mathbb{E}\langle \xi, \Gamma\Delta c\rangle = 0 \\
&\geq \mathbb{E}\|\xi\|^2 \\
&\qquad\qquad \mathbb{E}\langle \xi, f\rangle = 0 \text{ if } f \text{ is linear in } (w_a, w_b)\text{, or if } \mathbb{E}[\xi \mid w_a, w_b] = 0 \\
\mathbb{E}\|\Delta y - \Delta w\|^2 &= \mathbb{E}\|(\Gamma - I)\Delta c - \Delta e + \xi\|^2 \qquad \Delta y - \Delta w = (\Gamma - I)\Delta c - \Delta e + \xi \\
&= 2\,\mathrm{tr}\big[(\Gamma - I)\Sigma_c(\Gamma - I)^\top\big] + 2\,\mathrm{tr}\,\Sigma_u + \mathbb{E}\|\xi\|^2 \\
&\qquad\qquad \text{by (U): cross terms vanish} \\
\mathbb{E}\|\Delta y - \Delta w\|^2 - \mathbb{E}\|\Delta y - f\|^2 &\leq 2\,\mathrm{tr}\big[(\Gamma - I)\Sigma_c(\Gamma - I)^\top\big] + 2\,\mathrm{tr}\,\Sigma_u \qquad \text{previous lines} \\
&\overset{\Gamma=\rho I}{=} 2(1 - \rho)^2\,\mathrm{tr}\,\Sigma_c + 2\,\mathrm{tr}\,\Sigma_u \\
&= \big[(1 - \rho)^2 R + (1 - R)\big]\,\mathbb{E}\|\Delta w\|^2 \\
&\qquad\qquad \mathrm{tr}\,\Sigma_c = \tfrac{R}{2}\mathbb{E}\|\Delta w\|^2,\ \mathrm{tr}\,\Sigma_u = \tfrac{1-R}{2}\mathbb{E}\|\Delta w\|^2.
\end{aligned}
$$

Under (U) alone $\mathbb{E}\langle \xi, f\rangle$ need not vanish for a nonlinear $f$. Where the scalar family does not hold, the scalar value at $\hat{\rho}_{\mathrm{2SLS}}$ can understate the general one.

**Scale of Table S5.** The table reports contrasts under the ratio of summed errors; the addendum fixed, before any truth, a target-free denominator. With $T$ the noise covariance of one drug well and the pair's drug wells uncorrelated:

$$
\begin{aligned}
\theta_{\mathrm{RoS}}(f) &= \frac{\sum_i \|f_i - D_i\|^2 - \sum_i \|\Delta w_i - D_i\|^2}{\sum_i \|D_i\|^2} && f \text{ minus subtraction} \\
&\approx \frac{\mathbb{E}\|\Delta y - f\|^2 - \mathbb{E}\|\Delta y - \Delta w\|^2}{\mathbb{E}\|\Delta y\|^2} && f \text{ minus subtraction; } D_i = \Delta y_i \\
\mathbb{E}\|\Delta y\|^2 &= \operatorname{tr}\big(\Gamma \operatorname{Cov}(\Delta c)\Gamma^\top\big) + \operatorname{tr}\operatorname{Cov}(\xi) = 2\operatorname{tr}(\Gamma\Sigma_c\Gamma^\top) + 2\operatorname{tr} T && \text{by (U); } \operatorname{Cov}(\xi) = 2T \\
&\approx 2\big(\hat{\rho}^2_{\mathrm{2SLS}} \operatorname{tr}\hat{\Sigma}_c + \operatorname{tr}\hat{T}_l\big) && \Gamma = \hat{\rho}_{\mathrm{2SLS}} I,\ T \approx \hat{T}_l \text{ (step (b), Sec. Ext. 3.2)} \\
\theta^{\mathrm{plug}} &= -\frac{(1 - \hat{\rho}_{\mathrm{2SLS}} R)^2\, \mathbb{E}\|\Delta w\|^2}{\mathbb{E}\|\Delta y\|^2} && \text{best scalar (decomposition at } \kappa = 1) \\
\theta_{\mathrm{RoS}}(f) &\geq -\frac{\big[(1 - \hat{\rho}_{\mathrm{2SLS}})^2 R + (1 - R)\big]\mathbb{E}\|\Delta w\|^2}{\mathbb{E}\|\Delta y\|^2} && \text{best scalar; bound}
\end{aligned}
$$

with $\mathbb{E}\|\Delta w\|^2 = 2\operatorname{tr}(\hat{\Sigma}_c + \hat{\Sigma}_u)$ and $R = \operatorname{tr}\hat{\Sigma}_c / \operatorname{tr}(\hat{\Sigma}_c + \hat{\Sigma}_u)$, the reliability implied by $\hat{\Sigma}_c, \hat{\Sigma}_u$. These are population values: line centring and pairs within one processing batch can correlate the plate states (next paragraph).

**Correlated plate states.** If $\operatorname{Cov}(c_a, c_b) = C \neq 0$ (centring at the line mean over $N_p$ exchangeable plates gives $C \approx -\Sigma_c/(N_p - 1)$; plates of one processing batch add a positive part), the chains for (i), (ii) and the bound hold with $\operatorname{Cov}(\Delta c) = 2\Sigma_c - C - C^\top$ and $\operatorname{Cov}(\Delta e)$ in place of $2\Sigma_c$ and $2\Sigma_u$, provided $\Delta c$ stays uncorrelated with $\Delta e$ and $\xi$; the best linear predictor is then $\Gamma \operatorname{Cov}(\Delta c)\big(\operatorname{Cov}(\Delta c) + \operatorname{Cov}(\Delta e)\big)^{-1}\Delta w$, which the per-unit filter of (S6) matches only when $C = 0$ and the noises of the two units are uncorrelated.

**Proposition S5.** (a) For any matrix $A$:

$$
\begin{aligned}
\mathbb{E}\|\Delta y - A\Delta w\|^2 &= \mathbb{E}\|\Delta y - \beta^*\Delta w\|^2 - 2\operatorname{tr}\Big((A - \beta^*)\,\mathbb{E}\big[\Delta w(\Delta y - \beta^*\Delta w)^\top\big]\Big) \\
&\quad + \operatorname{tr}\big((A - \beta^*)S(A - \beta^*)^\top\big) \\
&= \mathbb{E}\|\Delta y - \beta^*\Delta w\|^2 + \operatorname{tr}\big((A - \beta^*)S(A - \beta^*)^\top\big) \\
& && \text{normal equations of (ii)} \\
\Gamma - \beta^* &= \Gamma\big(\Sigma_c + \Sigma_u - \Sigma_c\big)(\Sigma_c + \Sigma_u)^{-1} = \Gamma\Sigma_u(\Sigma_c + \Sigma_u)^{-1} && A = \Gamma \\
\operatorname{tr}\big((\Gamma - \beta^*)S(\Gamma - \beta^*)^\top\big) &= 2\operatorname{tr}\big(\Gamma\Sigma_u(\Sigma_c + \Sigma_u)^{-1}\Sigma_u\Gamma^\top\big) && S = 2(\Sigma_c + \Sigma_u) \\
&\overset{\text{scalar}}{=} 2K\rho^2(1 - R)\sigma_u^2 = \rho^2(1 - R)^2\,\mathbb{E}\|\Delta w\|^2 \\
& && \mathbb{E}\|\Delta w\|^2 = 2K(\sigma_c^2 + \sigma_u^2)
\end{aligned}
$$

and $A = I$ gives subtraction's excess $\operatorname{tr}\big((I - \beta^*)S(I - \beta^*)^\top\big)$, which is $(1 - \rho R)^2\mathbb{E}\|\Delta w\|^2$ in the scalar case. (b) A half of a unit's DMSO data has noise covariance $2\Sigma_u$; the halves' pair contrasts $\Delta w^{(h)} = \Delta c + \Delta e^{(h)}$ share $\Delta c$ and carry independent noises of covariance $4\Sigma_u$:

$$
\begin{aligned}
\operatorname{Cov}(\Delta w^{(1)}, \Delta w^{(2)}) &= \operatorname{Cov}(\Delta c) = 2\Sigma_c && \operatorname{Cov}(\Delta e^{(1)}, \Delta e^{(2)}) = 0 \\
r &= \frac{2\sigma_c^2}{2\sigma_c^2 + 4\sigma_u^2} = \frac{\sigma_c^2}{\sigma_c^2 + 2\sigma_u^2}, \qquad \frac{2r}{1 + r} = \frac{\sigma_c^2}{\sigma_c^2 + \sigma_u^2} = R \\
& && \text{scalar case; Spearman–Brown.}
\end{aligned}
$$

The three score estimators of Sec. Ext. 3.2 are each consistent under their own regularity conditions; nothing is claimed about their finite-sample ranking. $\square$

**Proposition S6 (proxy ceiling and fusion).** (i) For fixed $v \neq 0$, $\|\alpha v - \Delta y\|^2$ is minimised at $\alpha = \langle v, \Delta y\rangle/\|v\|^2$, with value $\|\Delta y\|^2 - \langle v, \Delta y\rangle^2/\|v\|^2 = \|\Delta y\|^2(1 - \cos^2(v, \Delta y))$. The conditional mean is the $L^2$ projection onto the functions of $(w_a, w_b)$, so $\mathbb{E}\|\Delta y - h\|^2 = \mathbb{E}\|\Delta y - \mathbb{E}[\Delta y \mid w_a, w_b]\|^2 + \mathbb{E}\|\mathbb{E}[\Delta y \mid w_a, w_b] - h\|^2$ for every square-integrable $h(w_a, w_b)$, whatever its function class. (ii) With $\hat{g}_k = g + \eta_k$ and $P = (V_1^{-1} + V_2^{-1})^{-1}$ the fused error is $P(V_1^{-1}\eta_1 + V_2^{-1}\eta_2)$, of covariance $P(V_1^{-1} + V_2^{-1})P = P$ when $\operatorname{Cov}(\eta_1, \eta_2) = 0$; $V_1^{-1} + V_2^{-1} \succeq V_k^{-1}$ and the order-reversal of the inverse on positive definite matrices give $P \preceq V_k$. For $\omega\hat{g}_1 + (1-\omega)\hat{g}_2$ the risk given $x$ is $\omega^2 \operatorname{tr} V_1(x) + (1-\omega)^2 \operatorname{tr} V_2(x)$, minimised at $\omega^*(x) = \operatorname{tr} V_2(x)/(\operatorname{tr} V_1(x) + \operatorname{tr} V_2(x))$. Neither part says the variances are known; plug-in variances that are too small over-weight the estimate they describe (App. V). □

**Proposition S8.** (a) The map $L_R : (a, \lambda) \mapsto (a_{d(r)} + \lambda_{u(r)})_{r \in R}$ has kernel $\{a_d = v_{C(d)}, \lambda_u = -v_{C(u)}\}$: along a path $d - u - d'$, $a_d = -\lambda_u = a_{d'}$, so $a$ is constant on each component and $\lambda$ minus that constant; such vectors vanish on every edge. Hence $\dim \ker L_R = K n_C$, contrasts within a component and predictions with $C(d) = C(u)$ are identified, and the other $n_C - 1$ $K$-vectors are free. (b) With an identified bridge, $\tilde{Y}_r = Y_r - B_l - h(\hat{P}_u)$ has conditional mean $a_d + \beta_l$; the residual $\mu_u - h(\hat{P}_u) + \varepsilon_r$ has mean zero, so it is noise, and $(a, \beta)$ is identified on the connected drug–line graph up to one global split. (c) A DMSO “drug” with known effect zero on every unit connects the graph and pins every constant; with $W - B = A\mu + \xi$ the glue between components is off by $(I - A)(\bar{\mu}_C - \bar{\mu}_{C'})$. □

**Proposition S9.** (i) Under regular coefficients, $v_t^u = \mathbb{E}[\varphi(Z_1^0) \mid Z_t^0 = \cdot]$ solves $\partial_t v + \mathcal{L}_t^{0,u} v = 0$, $v_1 = \varphi$. Apply Itô’s formula to $v_t^u(Z_t^r)$ along the drug-on path, whose generator is $\mathcal{L}_t^{0,u} + b_r \cdot \nabla$: the drift terms reduce to $b_r \cdot \nabla v_t^u$; take expectations and use $\mathcal{L}_0 = 0$, i.e. $\mathbb{E}_{\rho_u} v_0^u = \mathbb{E}_{\rho_u} \varphi$; $b_r$ depends on the unit only through $c_u$ in $s_r$, as $f_1$ has no unit input. (ii) If $f_0 + f_1 = f_0' + f_1'$ on the observed rows, $g = f_0 - f_0' = f_1' - f_1$ depends on neither the unit (through $f_1$) nor the drug (through $f_0$) on each connected piece of the per-line design, hence is constant on its components; both drug-off flows preserve every $\rho_u$, so $\nabla \cdot (\rho_u g) = 0$ under the stationary form, which excludes nonzero $z$-constant $g$ (a translation moves the mean) but admits rotations $g = \Sigma S(z - m)$, $S^\top = -S$, for Gaussian laws (in general, every $g$ with $\nabla \cdot (\rho_u g) = 0$ for all units of the component). (iii) If $\chi(z, t, \kappa_0(l), \mathrm{ctx}) = 0$, then $g$ and $g + \chi$ share the drug-off flow and $\mathcal{L}_0$, while their drug-on drifts differ by $\chi(z, t, \kappa_r, \mathrm{ctx}_u)$, an arbitrary function of the unit. The drift is not identified in general: in two dimensions, $f_0 = -\kappa z + \omega R z$ ($R$ a rotation by a right angle) and a constant force $\beta$ give the same laws for a one-parameter family of $(\omega, \beta)$. □

**Proposition S2.** With $e_j = \tilde{y}_j / \|\tilde{y}_j\|$ and $g_r = e_r - |\mathcal{O}(r)|^{-1} \sum_{j \in \mathcal{O}(r)} e_j$, $\mathrm{corr}_g(x, y_j) = \langle \tilde{x}/\|\tilde{x}\|, e_j \rangle$, so $\mathrm{gap}_w(x) = \langle \tilde{x}, g_r \rangle / \|\tilde{x}\|$ for every $x$, linear in $\tilde{x}$ up to its norm. Split $\tilde{p}_r = \tilde{\hat{s}}_u + \tilde{\hat{\delta}}_r$ and use $\langle \tilde{\hat{\delta}}_r, g_r \rangle = \|\tilde{\hat{\delta}}_r\| \, \mathrm{gap}_w(\hat{\delta}_r)$, likewise for $\hat{s}_u$. Cauchy–Schwarz gives $|\mathrm{gap}_w(x)| \leq \|g_r\| \leq 2$. If $\mathcal{O}(r)$ is all other rows of the unit, $\sum_r g_r = \frac{m}{m-1} \sum_r (e_r - \bar{e}_u) = 0$, with $m$ the number of scored rows of the unit, and $\tilde{\hat{s}}_u$ is common to the unit. No assumption on the norms of the targets is used. On the inner split the largest absolute drug mean of $\epsilon_r$ over the models is 0.0083. □

**Corollary S7.** By (A1), $t_r^{\mathrm{sys}} = Y_r - \bar{Y}_S = (\mu_u - \bar{\mu}_S) + (\delta - \bar{\delta}_S) + (\varepsilon_r - \bar{\varepsilon}_S)$, while on one unit $\mu_u$ cancels from $Y_r - \bar{Y}_{O_r}$. For $q_r = B_l + h(\hat{P}_u)$ the row-averaged centred covariance with $t^{\mathrm{sys}}$ is $|S|^{-1} \sum_r \langle h_u - \bar{h}_S, t_r^{\mathrm{sys}} \rangle$; the drug and noise cross terms have mean zero by (A3)–(A5), and with $\mathbb{E}[h_u \mid \mu] = \mu_u$ (A6) and independent DMSO laws across units the plate term has expectation $|S|^{-1} \sum_r \mathbb{E}\|\mu_{u(r)} - \bar{\mu}_S\|^2 > 0$. Pearson correlation is a norm-weighted mixture over any split of the target, so this covariance enters every model’s score. □

**Theorem S10.** $\Delta = A_\tau u$ is a linear image of a Gaussian process, so $\Delta \sim \mathcal{GP}(0, k_D \otimes k_L \otimes A_\tau \Sigma_u A_\tau^\top)$. With $\Sigma_e \propto A_\tau \Sigma_u A_\tau^\top$ the joint law of $(\Delta, \bar{y}_M)$ is matrix normal with one gene covariance for signal and noise, so the posterior mean does not depend on it and is the scalar-kernel posterior mean applied gene by gene, i.e. the kernel-ridge solution [Kimeldorf and Wahba, 1970]. Writing $K_D = cJ + K_D'$, $\hat{F} = K_D \alpha K_L$ splits into $cJ\alpha K_L$, identical for every drug, and $K_D' \alpha K_L$. Without the noise condition, kernel ridge per gene is the posterior mean of a model with misspecified gene noise. □

**Lemma S26** (EM fill-in)**.** *Let $K = K_D \otimes K_L$, $\lambda > 0$, $S = K(K + \lambda I)^{-1}$, and $T(F) = S\,Z(F)$ with $Z(F)$ equal to $\bar{y}$ on $M$ and to $F$ off $M$. Then $\hat{F}$ of Theorem S10 is the unique fixed point of $T$.*

*Proof.* Let $\alpha = (K_{MM} + \lambda I)^{-1} \bar{y}_M$ and $\tilde{\alpha}$ equal $\alpha$ on $M$ and 0 off $M$. Then $(K + \lambda I)\tilde{\alpha}$ is $K_{MM}\alpha + \lambda\alpha = \bar{y}_M$ on $M$ and $K_{\cdot M}\alpha = \hat{F}$ off $M$, i.e. $Z(\hat{F})$, so $T(\hat{F}) = K\tilde{\alpha} = \hat{F}$. $T$ is affine;

its linear part acts on the off-$M$ coordinates as a principal sub-block of $S$, and $\|S\| < 1$ for $\lambda > 0$, so $T$ is a contraction there and the fixed point is unique. Numerically (B-T0), the over-relaxed EM of `kron_em` matches the direct solve to a relative error of $5 \times 10^{-8}$ on 11,020 observed (drug, line) cells. □

**Proposition S14.** The DMSO mean is $\mu_0 = m_0 + K_0^{-1} F_p$, the mean of $W$. The drug-well mean at $\tau$ is $\mu_d^\infty + e^{-\tau K_d}(\mu_0 - \mu_d^\infty)$ with $\mu_d^\infty = m_d + K_d^{-1} F_p$. Differentiating in $F_p$ gives $\partial Y/\partial F_p = K_d^{-1} + e^{-\tau K_d}(K_0^{-1} - K_d^{-1})$ and $\partial W/\partial F_p = K_0^{-1}$, and $\Gamma_d = (\partial Y/\partial F)(\partial W/\partial F)^{-1}$. With an independent readout offset $\delta b$ of covariance $S_b$ and force-driven variance $A = \operatorname{Cov}(K_0^{-1}\delta F)$, the population IV coefficient is $(\Gamma_d A + S_b)(A + S_b)^{-1} = I + (\Gamma_d - I)\Pi$, $\Pi = A(A + S_b)^{-1}$. □

**Proposition S19.** $D\nabla \log \rho_F = -D\nabla\Phi + F$ equals the drift, so the flux $J = \rho_F(f - D\nabla \log \rho_F)$ vanishes and $\rho_F$ is stationary (detailed balance). $\rho_F$ is an exponential family in the natural parameter $\eta = D^{-1}F$, so $\partial\mathbb{E}[Z]/\partial\eta = \operatorname{Cov}(Z)$ and $\partial\mathbb{E}[Z]/\partial F = \operatorname{Cov}(Z)D^{-1}$. The ratio of the drug and control responses is $\Sigma_d\Sigma_0^{-1}$. □

**Proposition S20.** $K_0 D = D K_0^\top$ gives $K_0^{-1} D K_0^\top = D$, so $\Sigma_0 = K_0^{-1} D$ solves $K_0\Sigma + \Sigma K_0^\top = 2D$. Then $\Gamma_d(\infty)\Sigma_0 = K_d^{-1} K_0 K_0^{-1} D = K_d^{-1} D$, which is symmetric iff $K_d^{-1} D = D K_d^{-\top}$, i.e. $D K_d^\top = K_d D$. For the last equivalence, $\Gamma_d = \Sigma_d\Sigma_0^{-1}$ means $\Sigma_d = K_d^{-1} D$; substituting into $K_d\Sigma_d + \Sigma_d K_d^\top = 2D$ gives $K_d^{-1} D K_d^\top = D$. □

**Proposition S17.** The bridge equation gives $\mathbb{E}[qY] = \mathbb{E}[q\,\mathbb{E}(h_0 \mid Z, T)] = \mathbb{E}[qh_0]$ for any $q(Z, T)$, so the left side is $\mathbb{E}[w\partial_T h_\theta] + \mathbb{E}[q(h_0 - h_\theta)] - \theta$. The Riesz property of $q_0$, $\mathbb{E}[q_0 g] = \mathbb{E}[\alpha^W g] = \mathbb{E}[w\partial_T g]$ for $g(W, T)$, gives $\mathbb{E}[w\partial_T h_\theta] - \theta = \mathbb{E}[q_0(h_\theta - h_0)]$. Adding gives the product. □

**Lemma S18.** Multiply $\partial_t\rho = -\nabla \cdot J$ by $\varphi$, integrate over the ball of radius $R$ and integrate by parts twice: $\int \varphi\,\partial_t\rho = \int \rho\mathcal{L}\varphi - \oint(\varphi J + \rho D\nabla\varphi) \cdot n$. Let $R \to \infty$. □

**Proposition S13.** With $V = |z - z^*|^2$, $\mathcal{L}V = 2\langle z - z^*, f\rangle + 2\operatorname{tr} D \leq -2aV + 2(b + \operatorname{tr} D)$. For $\mathcal{W} = e^{\varepsilon V}$, $\mathcal{L}\mathcal{W} = \varepsilon\mathcal{W}\big(\mathcal{L}V + 4\varepsilon(z - z^*)^\top D(z - z^*)\big) \leq \varepsilon\mathcal{W}(-aV + c)$ when $\varepsilon \leq a/(4\|D\|)$, hence $\mathcal{L}\mathcal{W} \leq -\lambda\mathcal{W} + C$, and Dynkin's formula with Grönwall's inequality gives $\mathbb{E}\mathcal{W}(\zeta_t) \leq e^{-\lambda t}\mathbb{E}\mathcal{W}(\zeta_0) + C/\lambda$. Gaussian-type tails make every polynomially weighted surface integral vanish. □

**Proposition S22.** For Gaussian $\rho$ and quadratic $g$, Stein's lemma gives $\operatorname{Cov}(Z, g) = \Sigma\,\mathbb{E}[\nabla g] = \Sigma(b - Am)$, and Isserlis' theorem gives $\operatorname{Cov}((Z - m)(Z - m)^\top, g) = -\Sigma A\Sigma$ (only the quadratic part contributes: $\mathbb{E}[XX^\top X^\top AX] - \Sigma\operatorname{tr}(A\Sigma) = 2\Sigma A\Sigma$ for $X \sim N(0, \Sigma)$). Theorem S21 with $\varphi = z$ and $\varphi = (z - m)(z - m)^\top$ gives (S22). Linear drift and quadratic $g$ preserve the Gaussian form of $n_t$. The mass-conserving process with $f'_t$ has $\frac{\mathrm{d}}{\mathrm{d}t}\mathbb{E}Z = \mathbb{E}f'_t(Z) = \dot{m}_t$ and $\dot{\Sigma} = -(K + \frac{1}{2}\Sigma A)\Sigma - \Sigma(K + \frac{1}{2}\Sigma A)^\top + 2D = -K\Sigma - \Sigma K^\top - \Sigma A\Sigma + 2D$, since $\Sigma A\Sigma$ is symmetric. Both start from the same Gaussian, so their marginals agree for all $t$. Finally $\frac{\mathrm{d}}{\mathrm{d}t}\log M = \mathbb{E}_\rho[g] = g_0 + b^\top m - \frac{1}{2}\mathbb{E}[Z^\top AZ]$. □

**Proposition S23.** At stationarity of the survivors' moments, (S22) gives $(K_d + \Sigma_d A_d)m = K_d m_d + F + \Sigma_d b$, with $\Sigma_d$ independent of $F$, so $\partial m/\partial F = (K_d + \Sigma_d A_d)^{-1}$; for DMSO without selection $\partial W/\partial F = K_0^{-1}$. (i) For $K_d = K_0 = D = I$, $\Sigma_d$ is a function of $A_d$, and $\Gamma_d = (I + \Sigma_d A_d)^{-1}$ has eigenvalues $1/(1 + \sigma_i\alpha_i) \leq 1$. (ii) With $\Sigma_0 = K_0^{-1} D$, $\Gamma_d\Sigma_0 = (K_d + \Sigma_d A_d)^{-1} D$ is symmetric iff $(K_d + \Sigma_d A_d)D = D(K_d + \Sigma_d A_d)^\top$; with $K_d D = D K_d^\top$ this reduces to $\Sigma_d A_d D = D A_d\Sigma_d$. □

**Proposition S24 and Corollary S25.** By Girsanov's theorem relative to the diffusion $\sqrt{2D_T}\,B$ started at $z_0$, $\rho_\tau(z \mid z_0) = \phi_\tau(z - z_0)\,\mathbb{E}\big[\exp\big(\int_0^\tau \langle(2D)^{-1}f(\zeta_t), \mathrm{d}\zeta_t\rangle - \frac{1}{4}\int_0^\tau f^\top D^{-1}f\,\mathrm{d}t\big) \,\big|\, X_\tau = z\big]$, where $\phi_\tau$ is the $N(0, 2D\tau)$ density and $X$ is a Brownian bridge. At $z = z_0$ the bridge is a loop of duration $\tau$. Converting the Itô integral to Stratonovich form contributes $-\frac{1}{2}\int_0^\tau \nabla \cdot f\,\mathrm{d}t$, while the Stratonovich integral along a short loop has mean $O(\tau^2)$. Expanding the conditional expectation gives (S23), the Onsager–Machlup expansion [Dürr and Bach, 1978]; $\log\phi_\tau(0) = -\frac{k}{2}\log(4\pi\tau) - \frac{1}{2}\log\det D$. Differentiating in $T$ gives the corollary. For (iii), $f_T(z_0) = c_T$ and $\nabla \cdot f_T = \nabla \cdot f_0$ does not depend on $T$, so the order-$\tau$ term is $\frac{1}{4}\partial_T\|c_T\|^2_{D^{-1}}$. □

**Table S35: Plate differences of one drug and line on two plates: full table** (Fig. S2 of Part I; relative error $\|\hat{D} - D\|^2/\|D\|^2$). Development: per-drug means, drug-bootstrap intervals; third column: paired difference to the fitted scalar (negative = better). Last column: the same estimators frozen on the new plates, pre-registered; per-line means and intervals. $^{*}$Fitted to plate-pair targets of the other folds. $^{\dagger}$Development columns post hoc or exploratory. $^{\S}$On the 555 new pairs where fixed effects are defined. $^{¶}$An implementation reference of the pre-registered per-component denoisers (fixed before the run, not itself a registered decision). Overlapping intervals in Fig. S2 do not mean “no clear difference”: a paired difference cancels what is hard for every correction and can exclude zero when the bars overlap (on the new plates, per-component Gaussian minus Wiener is $-0.019$ $[-0.031, -0.008]$). On the new plates the mixed-model plug-in of Fig. S2 is frozen from the development folds. Fourth column: mean cosine between $\hat{D}$ and $D$ (direction only; App. Fig. S7). $^{\sharp}$Post hoc, added after the rest of the table: from the stored per-pair errors or levels of the same pairs, folds and bootstrap; not registered; the per-component Gaussian minus $\hat{\kappa}$ is a point estimate only (no per-pair file of E1.n was stored). –, last column: not part of the registered new-plate test, which carried only the estimators frozen in Addenda E1.f, E1.g, E1.dr and E1.n to the new plates; –, plug-in re-estimated on the new plates: it has no development value; –, noise ceiling: not a prediction, so no paired difference or cosine. Row definitions: the paragraph below the table.

| | 2,250 development pairs (6 plates) | | | 1,630 pairs, 8 new plates |
| --- | --- | --- | --- | --- |
| Plate correction | rel. error↓ | minus $\hat{\kappa}\times$DMSO | cosine↑ | rel. error↓ (frozen) |
| *Identify only: a bridge applied to the raw DMSO proxy* | | | | |
| no correction (predict no plate difference) | 1 (by definition) | +0.164 [+0.045, +0.273] | 0 | 1 |
| DMSO subtraction ($\Gamma = I$) | 1.231 [1.029, 1.456] | +0.395 [+0.289, +0.509] | 0.493 | 1.217 [1.127, 1.310] |
| linear bridge, ridge toward $I$ (the plate term of the predictors’ skeleton) | 1.0004 [0.8517, 1.1732] | +0.164 [+0.112, +0.227] | 0.509 | – |
| free linear bridge $\hat{\Gamma}$ (2SLS) | 0.946 [0.814, 1.096] | +0.110 [+0.076, +0.152]$^{\sharp}$ | 0.501 | 0.988 [0.934, 1.046] |
| neural bridge (NPS) | 0.947 [0.817, 1.093] | +0.110 [+0.076, +0.152] | 0.502 | – |
| *Shrink by one scalar factor (the raw DMSO reading, or the neural bridge’s prediction)* | | | | |
| $\hat{\kappa}\times$DMSO, scalar fitted to plate-pair targets$^{*}$ | 0.836 [0.727, 0.955] | (reference) | 0.493 | 0.809 [0.767, 0.853] |
| $\hat{\rho}_{\mathrm{tr}}\hat{R}\times$DMSO, reliability from split cells | 0.915 [0.781, 1.067] | +0.079 [+0.048, +0.114] | 0.493 | – |
| $\hat{R}\times$neural-bridge prediction, reliability from split cells | 0.867 [0.753, 0.996] | +0.031 [+0.011, +0.053] | 0.502 | – |
| $\hat{\rho}_{\mathrm{tr}}\hat{R}_{\mathrm{well}}\times$DMSO, reliability from split wells$^{\dagger}$ | 0.823 [0.720, 0.935] | -0.013 [-0.024, -0.005] | 0.493 | 0.841 [0.794, 0.891] |
| *Identify, then denoise: $\hat{\Gamma}(\hat{c}_a - \hat{c}_b)$ with $\hat{c}_u$ from Tweedie’s formula* | | | | |
| Gaussian prior (matrix Wiener filter), cell-level noise | 0.809 [0.707, 0.921] | -0.027 [-0.054, -0.001] | 0.504 | 0.802 [0.770, 0.836] |
| Gaussian prior (matrix Wiener filter), well-level noise: identify-then-denoise$^{\dagger}$ | 0.776 [0.695, 0.867] | -0.060 [-0.107, -0.018] | 0.495 | 0.801 [0.772, 0.831] |
| neural-bridge prediction rescaled by the Wiener shrink factor$^{\dagger}$ | 0.785 [0.701, 0.877] | -0.051 [-0.090, -0.018] | 0.502 | – |
| kernel score (KDE), well-level noise$^{\dagger}$ | 0.939 [0.869, 1.018] | +0.103 [+0.042, +0.157] | 0.403 | – |
| neural score network, well-level noise$^{\dagger}$ | 0.845 [0.751, 0.953] | +0.009 [-0.022, +0.038] | 0.496 | – |
| *Reference from shared drugs (no DMSO reading)* | | | | |
| unit fixed effects, plates linked by shared drugs | 0.755 [0.657, 0.863] | -0.081 [-0.154, -0.003] | 0.575 | 0.978 [0.893, 1.058]$^{\S}$ |
| *Richer corrections tried after the first fresh-plate look (Sec. Ext. 6.3)* | | | | |
| fusion with fixed effects (inverse-variance)$^{\dagger}$ | 0.690 [0.608, 0.776] | -0.146 [-0.203, -0.098] | 0.581 | 0.811 [0.780, 0.842] |
| doubly robust: identify-then-denoise + Riesz-weighted fixed-effect residual$^{\dagger}$ | 0.841 [0.742, 0.950] | +0.005 [-0.039, +0.051] | 0.520 | 0.836 [0.791, 0.881] |
| per-component mixture prior (Tweedie)$^{\dagger}$ | 0.760 [0.674, 0.855] | -0.076 [-0.115, -0.040] | 0.511 | 0.778 [0.747, 0.809] |
| its per-component Gaussian reference$^{¶}$ | 0.790 [0.694, 0.901] | -0.046 (point)$^{\sharp}$ | 0.514 | 0.782 [0.749, 0.817] |
| *Post hoc comparators of Table S2 (same pairs, folds and bootstrap)*$^{\sharp}$ | | | | |
| median of the plate’s other drug wells, $Z_a - Z_b$ | 0.689 [0.615, 0.769] | -0.147 [-0.224, -0.082] | 0.599 | 0.733 [0.686, 0.781] |
| mixed-model plug-in $\hat{B}(w_a - w_b)$, frozen from the development folds | 0.800 [0.695, 0.916] | -0.037 [-0.055, -0.019] | 0.522 | 0.821 [0.781, 0.861] |
| the same, re-estimated on the new plates | – | – | – | 0.772 [0.732, 0.814] |
| Wiener filter alone ($\Gamma = I$; denoise only) | 0.865 [0.755, 0.989] | +0.029 [+0.006, +0.054] | 0.493 | 0.836 [0.792, 0.882] |
| $\hat{\rho}_{\mathrm{tr}}\times$Wiener filter ($\Gamma = \hat{\rho}_{\mathrm{tr}} I$) | 0.792 [0.700, 0.891] | -0.044 [-0.074, -0.018] | 0.493 | 0.798 [0.763, 0.834] |
| noise ceiling (perfect correction, cell-sampling noise only) | 0.335 [0.302, 0.372] | – | – | 0.589 [0.552, 0.630] |

### J Tahoe Plate Pairs: Every Correction, Plate-Level Readings and Detail

Does a correction remove the plate difference, and how firm is each plate-pair contrast (main paper, Sec. 5.1; the reading in full: App. A.3)? This appendix gives the value of every correction on every pair set (App. J.1), the plate-level reading of every contrast with its minimum detectable effect, size and calibration (App. J.2), the reliability-inflation bound (App. J.3), the replicate-plate and well-position tests (App. J.4) and the catalogue of richer corrections (App. J.5). On Tahoe every plate-level and ratio-of-sums reading is post hoc; App. K reads every plate-pair result under both summaries.

#### J.1 Plate pairs in detail

**Rows of Table S35.** Every row predicts the plate difference $D$ of one drug and line on two plates from the two units’ data; $w_u$ is the line-centred DMSO reading, and $\hat{\rho}_{\mathrm{tr}}$ in a row label is $\mathrm{tr}\,\hat{\Gamma}_f/K$ of fold $f$’s free bridge (on the new plates, of the frozen bridge, the mean of the fold bridges: 0.817; the single fit of Table S41 gives 0.822). *Linear bridge, ridge toward $I$*: the 2SLS bridge with the predictors’ ridge penalty on $\Gamma - I$ (App. P) applied to the raw reading, $\hat{D} = \hat{\Gamma}_{\mathrm{ridge}}(w_a - w_b)$; it is the plate term inside the predictors’ skeleton $s_r$ (Table S1), not the skeleton itself, which adds the drug and line effects. The free bridge is the same fit with a negligible ridge. *Neural bridge (NPS)*: the linear plate term is replaced by $c_u = h_\theta(\text{the unit's DMSO cells})$, a set encoder with a network head, fitted on the fold's fit rows so that the residual shift $S_r - c_u$ is uncorrelated with smooth functions of the instrument (a kernel maximum-moment restriction, Sec. Ext. 3.1; centring within line and drug–plate component; ridge and training length fixed once, App. V); a pair is predicted by $(W_a + c_a) - (W_b + c_b)$, without shrinkage. *$\hat{R}\times$neural-bridge prediction*: that prediction times the fold's split-cell reliability $\hat{R}_f$; it has no $\hat{\rho}_{\mathrm{tr}}$ factor, because the bridge already carries the transfer. *Cell- and well-level noise*: cell-level noise (the model registered for E1.t) sets $\hat{\Sigma}_u$ to the covariance of all the unit's DMSO cells divided by their number and $\hat{\Sigma}_c$ to the cross-covariance of random halves of the unit's cells; well-level noise (identify-then-denoise) is Eq. (S12), with $\hat{\Sigma}_c$ the cross-covariance of the unit's two DMSO well means, so that well-to-well variation counts as noise. *Neural-bridge prediction rescaled by the Wiener shrink factor*: the neural bridge has no linear map to apply to $\hat{c}_u$, so its pair prediction is multiplied, pair by pair, by $\|\hat{c}_a - \hat{c}_b\|/\|w_a - w_b\|$ (well-level noise), an approximation fixed in Addendum E1.t, without refit; it is not $\hat{\Gamma}(\hat{c}_a - \hat{c}_b)$. *Kernel score (KDE)*: Tweedie's formula with a kernel density estimate of the readings, $\hat{c}_u = \sum_{j \neq u} \pi_j w_j$ with $\pi_j \propto \mathcal{N}(w_u; w_j, \hat{\Sigma}_u)$ over the other units' line-centred readings, then $\hat{\Gamma}$; its atoms are noisy readings, so its Gaussian limit is $\Sigma_w(\Sigma_w + \Sigma_u)^{-1} w_u$ with $\Sigma_w = \mathrm{Cov}(w_u) = \Sigma_c + \Sigma_u$, which shrinks less than the Wiener filter $\Sigma_c(\Sigma_c + \Sigma_u)^{-1} w_u$. *Neural score network*: a single noise-conditional score network on the full reading (inputs $w$ and $\log \operatorname{diag} \Sigma$), trained by denoising score matching on all units' readings with added noise and used in Tweedie's formula at the unit's own noise level; it is not cross-fitted, and it is neither the residual network nor the one-dimensional networks of Addendum E1.n. *Unit fixed effects*: least squares $Y_r = a_{d(r)} + \lambda_{u(r)} + \text{error}$ on the fold's fit rows without the pair's drug and without DMSO wells; the prediction $\lambda_a - \lambda_b$ is defined only when the two units are linked through shared drugs. It uses the other drugs, as the instrument does, but no DMSO reading, hence “reference from shared drugs”. *Fusion*: the inverse-variance combination of identify-then-denoise and fixed effects (Addendum E1.g). *Doubly robust*: identify-then-denoise $h$ plus the residual $\lambda_u - h_u$ of the fixed-effect unit effects on units linked by shared drugs, weighted by a Riesz representer $q$ that is linear in the instrument and fitted without outcomes (Addendum E1.dr); with $q = 0$ it is identify-then-denoise. *Per-component denoisers*: “component” here is a coordinate of the generalised eigenbasis of $(\hat{\Sigma}_c, \overline{\hat{\Sigma}}_u)$, in which $\hat{\Sigma}_c$ and the mean noise covariance are both diagonal, not a bridge component. Each coordinate is denoised alone by Tweedie's formula with a learned one-dimensional prior, a Gaussian mixture whose number of components is chosen by held-out likelihood (the mixture row) or a nonparametric maximum-likelihood grid prior of Kiefer and Wolfowitz fitted by EM (NPMLE; App. J.5); each is cross-fitted over unit folds, mapped back and multiplied by $\hat{\Gamma}$. *Per-component Gaussian reference*: the Gaussian posterior mean in the same basis, $\hat{z}_k = \lambda_k z_k/(\lambda_k + s_{uk})$, with $\lambda_k$ the generalised eigenvalues and $s_{uk}$ the unit's own noise variance on coordinate $k$; it equals the matrix Wiener filter when each unit's noise is proportional to the mean noise, so it differs from identify-then-denoise only by dropping the unit's off-diagonal noise terms in that basis. *Post hoc comparators* (Table S2): the median of the plate's other drug wells, $Z_a - Z_b$ (the instrument used as a plate normalisation); the plug-in $\hat{B} = \widehat{\mathrm{Cov}}(Y_r, W_u)\widehat{\mathrm{Var}}(W_u)^{-1}$ of App. G, cross-fitted on the development pairs and frozen as the mean of the fold estimates on the new plates, or re-estimated on the new plates without the pair's drug; the Wiener filter alone, $\hat{c}_a - \hat{c}_b$ ($\Gamma = I$, denoise only); and $\hat{\rho}_{\mathrm{tr}}(\hat{c}_a - \hat{c}_b)$. *Noise ceiling*: the mean over pairs of $\sigma_i^2/\|D_i\|^2$, with $\sigma_i^2$ the cell-sampling variance of the pair's drug-row means; it omits the truth's well-to-well noise, so it is a lower bound on the error of a perfect correction.

**Subtraction against no correction depends on the summary; so does a bridge alone.** Under the registered mean of per-pair ratios, raw subtraction has a higher error than no correction (Table S35; median 0.811), and again on the new plates; under the ratio of summed errors it has the lower error; neither direction is resolved at the plate level (App. Table S7). The bridges have a lower error than raw subtraction (neural − DMSO $-0.285$ $[-0.370, -0.205]$), but none is clearly below no correction: they fix the transfer, not the noise. Under the ratio of summed errors the free bridge (identify only) errs less than no correction on both pair sets (0.785 [0.682, 0.896] and 0.715 [0.664, 0.770]; post hoc, App. Table S37).

**Shrinkage helps; the noise is well-to-well.** One cross-fitted scalar on the raw DMSO difference ($\hat{\kappa} = 0.512$–$0.618$) reaches 0.836 [0.727, 0.955]. Prop. S1(ii) predicts $\kappa \approx \rho R$ with both factors estimable without targets. We pre-registered this with $R$ from split cells, and **the prediction was not supported**: $\hat{\rho}\hat{R} = 0.705$–$0.732$ lies above $\hat{\kappa}$ in every fold. Post hoc, splitting each unit's two *wells* gives a target-free scalar whose error is lower than the fitted one's ($-0.013$ [$-0.024$, $-0.005$]): well-to-well variation is noise that a cell split counts as signal ($\hat{R}_{\text{well}} = 0.683$–$0.694$ against $\hat{R} = 0.878$–$0.883$ from split cells). The cell-level reading is **overturned**.

**Identify, then denoise (post hoc on the development pairs).** The matrix Wiener filter with the free bridge reaches 0.809 [0.707, 0.921] with the pre-registered cell-level noise and 0.776 [0.695, 0.867] with well-level noise: lower than the fitted scalar ($-0.060$ [$-0.107$, $-0.018$]) and the neural bridge ($-0.171$ [$-0.237$, $-0.109$]). But it was selected post hoc among the estimators compared there and is not the lowest of them (fixed effects show no clear difference from it, $+0.021$ [$-0.058$, $+0.090$]; fusion and the nonlinear per-component denoisers are lower, App. J.5), its noise model is partly post hoc, and its gain over the scalar sits in plates 3, 9, 12 and 13, where it is still no better than no correction (1.142; per-component results in App. V). We therefore froze it and tested it on new plates.

**A pre-registered test on 8 plates outside the bench.** Before any expression value of a pair was read we fixed the estimator, the registered decisions F1–F4 and their predictions; the development $\hat{\Gamma}$ and $\hat{\kappa}$ stayed frozen and only the noise was re-estimated from the new DMSO wells. Each of F1–F4 came out as predicted (Table S35, last column). Identify-then-denoise reaches 0.801 [0.772, 0.831]; it has a lower error than no correction ($-0.199$ [$-0.228$, $-0.169$]) and, by line only, than DMSO subtraction ($-0.416$ [$-0.494$, $-0.339$]); without any target, it shows no clear difference from the frozen fitted scalar ($-0.008$ [$-0.032$, $+0.016$]); and it has a lower error than the target-free scalar ($-0.040$ [$-0.070$, $-0.010$]; no clear difference by plate pair). F1–F4 are all read by line, as registered. At the plate level (post hoc) only the gain over no correction (F2) is resolved, and under the ratio of summed errors both scalars err less than identify-then-denoise, so F3 and F4 hold only under the registered summary (App. A.3). **Caveat:** Adagrasib at 0.05 $\mu$M supplies 1,392 of the pairs (85%) and was used before on these plates (next paragraph). On the 238 pairs of the other drugs the contrasts F1–F4 still favour it (0.891 [0.835, 0.947]), but they lie on 4 plate pairs, and for Binimetinib every estimator has a higher error than none. Not supported: the predictions that the gain over subtraction is larger than on the bench (it is not), and that its error is close to that of fixed effects (it is lower, $-0.174$ [$-0.244$, $-0.105$]).

**A held-out compound (pre-registered; fresh by compound, not by plate).** For Adagrasib at 0.05 $\mu$M, held out of every fit and observed on all plates, the linear bridge predicts each plate's deviation from the line's cross-plate mean better than DMSO subtraction: per-line squared-error reduction $+0.164$ [$+0.110$, $+0.229$] with the registered $k = 10$ bridge components ($+0.147$ [$+0.102$, $+0.194$] with $k = 5$, $+0.260$ [$+0.186$, $+0.335$] with $k = 20$), on 557 rows in 40 training lines. The registered decision rule (gain interval above 0) holds. The registered size prediction (little gain or a loss on most lines) is not supported, in the bridge's favour. **Correction:** an earlier release reported values from a run of 2026-10-19, made before the validation seal; as Addendum A had registered, that run also scored 70 rows of 5 validation lines. The seal-safe rerun leaves them out (look ledger, Table S76), and every gain stays positive: each interval excludes 0 (App. V).

#### J.2 Plate-level readings of every plate-pair contrast (post hoc)

**The standard.** The registered intervals resample drugs (development) or lines (new plates). The primary plate-level reading of the revised protocol R2.0 (pre-registration file, 2026-11-01, written after the new-plate test had been read, so every reading below is post hoc) is the leave-one-plate-out jackknife over the 6 development and 8 new plates (Sec. Ext. 5); we apply it to every plate-pair contrast of the main paper's Fig. 2 (App. Table S7) and of Part I's Table S2.

**Headline contrasts, new plates.** Identify-then-denoise minus none $-0.199$ [$-0.328$, $-0.070$] ($p = 0.0083$, minimum detectable effect, MDE, as defined in Sec. Ext. 5: 0.178); the median of the plate's other drug wells minus none $-0.267$ [$-0.519$, $-0.014$] ($p = 0.041$, MDE 0.348); identify-then-denoise minus subtraction $-0.416$ [$-1.022$, $+0.191$] ($p = 0.149$, MDE 0.837; leave-one-out signs $--------$); subtraction minus none $+0.217$ [$-0.494$, $+0.928$] ($p = 0.494$, MDE 0.980). Only the gains over no correction are resolved.

**Size and calibration of the jackknife (post hoc).** The null simulation of Sec. Ext. 5 (20,000 replicates per scenario) runs on the stored pair-level outputs of each design: the 6 development plates on 5 plate pairs and the 8 new plates on 28. Each replicate draws a null contrast with the observed between-plate-pair excess variance placed on plates, on plate pairs or nowhere, and Gaussian or sign-flipped residual noise. At the nominal level of the 95% intervals the size over every simulated contrast and scenario is 0.023–0.118 on the development design (median 0.091; heterogeneous scenarios 0.083–0.118) and 0.005–0.058 on the new-plate design (median 0.011; heterogeneous 0.009–0.058). The calibrated critical value of $|t|$ is therefore up to 4.90 on the development design, against 2.571 nominal, and at most 2.47 on the new-plate design, against 2.365. Calibrated $p$-values (for each contrast, the largest over these scenarios of the share of null replicates with a $p$ at most the observed one; away from the tail this share can lie below the nominal $p$) of the resolved new-plate contrasts: identify-then-denoise minus none 0.0098 ($\overline{\text{rel}}$; nominal 0.0083) and 0.0013 (RoS; nominal 0.0009); the median of the plate's other drug wells minus none 0.044 ($\overline{\text{rel}}$; nominal 0.041) and 0.0010 (RoS); Holm over F1–F4 with calibrated $p$-values, F2 0.039 ($\overline{\text{rel}}$) and 0.0054 (RoS). Each stays below the nominal level. The unresolved new-plate contrasts stay unresolved: identify-then-denoise minus subtraction 0.149 ($\overline{\text{rel}}$) and 0.445 (RoS), subtraction minus none 0.482 and 0.153. The development contrasts were unresolved before calibration and stay so (identify-then-denoise minus none, calibrated 0.625). With the between-plate-pair variance of the development design placed on the new one, the new-plate calibrated $p$-values hardly move (identify-then-denoise minus none 0.011).

**Development plates.** Identify-then-denoise minus none $p = 0.644$ (MDE 1.591), minus subtraction $p = 0.424$ (MDE 1.828); subtraction minus none $p = 0.823$ (MDE 3.419); the median minus none $p = 0.284$ (MDE 0.906); none is resolved.

**Ratio of summed errors** (Sec. Ext. 5). Subtraction minus none $-0.221$ $[-0.286, -0.151]$ by line on the new plates (plate level $p = 0.144$) and $-0.117$ $[-0.265, +0.061]$ by drug on the development pairs ($p = 0.835$); identify-then-denoise minus none $-0.305$ $[-0.336, -0.272]$ by line (plate jackknife $-0.305$ $[-0.435, -0.175]$, $p = 0.0009$) and $-0.249$ $[-0.320, -0.180]$ by drug ($p = 0.431$); Holm-adjusted plate-level $p$-values over F1–F4 under both summaries, and the ratio of summed errors of every other plate-pair result, are in App. K.

**Where subtraction's excess sits** (registered summary, post hoc split). On the new plates the bottom quartile of $\|D_i\|^2$ carries 24% of the weight and 138% of subtraction minus none, and the other pairs contribute $-0.083$; on the development pairs 26%, 112% and $-0.027$. Dropping the bottom quartile gives $-0.121$ $[-0.195, -0.045]$ on the new plates (plate level $p = 0.454$) and $+0.042$ $[-0.127, +0.224]$ on the development pairs ($p = 0.965$); dropping the bottom tenth gives $+0.040$ $[-0.041, +0.127]$ and $+0.124$ $[-0.046, +0.315]$. The sign flips only on the new plates and only when the whole bottom quartile is dropped.

**The sign rule (main paper, Sec. 4; Eq. (S10)) in the isotropic case.** With $\Gamma = \rho I$, $\Sigma_c = \sigma_c^2 I$ and $\Sigma_u = \sigma_u^2 I$ in $K$ coordinates, and the truth's well noise $\xi$ uncorrelated with $c_a, c_b, e_a, e_b$, a pair has $D = \rho(c_a - c_b) + \xi$ and subtraction predicts $w_a - w_b = (c_a - c_b) + (e_a - e_b)$, so $\mathbb{E}\|w_a - w_b - D\|^2 - \mathbb{E}\|D\|^2 = 2K\left[(1 - 2\rho)\sigma_c^2 + \sigma_u^2\right]$: subtraction has the lower expected error if and only if $\sigma_u^2/\sigma_c^2 < 2\rho - 1$, and the truth's noise cancels from the comparison. The ratio of summed errors estimates these expected errors; the mean of per-pair ratios does not.

**Table S2.** Identify-then-denoise minus the Wiener filter with $\Gamma = I$: $p = 0.589$ (development), 0.615 (new plates); minus $\hat{\rho}_{\text{tr}} \times$Wiener: 0.852, 0.931; minus the median of the plate's other drug wells: 0.676, 0.311; none is resolved under the registered summary (ratio of summed errors: App. Table S37).

**Secondary plate-level readings** of the same script (new plates; the dyadic cluster-robust variance, the pigeonhole bootstrap over plates and the plate-pair wild cluster bootstrap; R2.0 lets none of them decide): identify-then-denoise minus subtraction $p = 0.015$, $0.050$ and $0.0003$, smaller than its jackknife $p$; subtraction minus none 0.194, 0.423 and 0.367; identify-then-denoise minus the median 0.095, 0.166 and 0.065.

**Plate-pair bootstrap** (the sensitivity registered with the new-plate test): on the new plates subtraction 1.132 [0.962, 1.312] (minus none $+0.132$ $[-0.038, +0.312]$), identify-then-denoise minus subtraction $-0.346$ $[-0.489, -0.215]$, minus none $-0.213$ $[-0.266, -0.160]$ and minus the fitted scalar $\hat{\kappa}$ $+0.011$ $[-0.024, +0.045]$, and for Table S2 $-0.008$ $[-0.044, +0.027]$, $+0.019$ $[-0.000, +0.038]$ and $+0.081$ $[+0.044, +0.116]$. It ignores that the pairs share plates and changes the estimand: it averages plate-pair means, so each plate pair weighs the same however many lines it holds (identify-then-denoise 0.787 [0.734, 0.840] under it); the development set has only 5 plate pairs, too few for it ($-0.117$ $[-0.187, -0.034]$, $-0.056$ $[-0.108, -0.005]$, $+0.037$ $[-0.156, +0.188]$; not used). On the development pairs $\hat{\Gamma}$ is cross-fitted over drugs, not plates: it is fitted on the same plates, so it saw the pair's plate states through other drugs' rows; on the new plates it is frozen. The analysis reproduces exactly every row it shares with Table S35.

##### J.3 The reliability-inflation bound (post hoc)

The main paper finds that $\hat{\Gamma}$ adds about one extra shrink factor to the shrunk reading (Sec. 5.1; App. A.3; Sec. Ext. 6.1). This subsection asks whether the extra shrink factor $\hat{\rho}_{\mathrm{tr}}$ of identify-then-denoise could come from a DMSO-only term $\phi_u$ (App. G), which inflates the split-well estimate of $\Sigma_c$, rather than from the transfer. The analysis is post hoc and exploratory (development plates, written after the main analyses); its rules, estimators and reading were written to a freeze file, with the script's sha256, before any data were read. *Moments* (the 300 units and 12,893 rows of the 6 development plates; line centring, row weights): $C_{WW} = \widehat{\mathrm{Cov}}(W_{u1}, W_{u2})$, the split-well covariance, which estimates $\Sigma_c + \Sigma_\phi$; $C_{YW} = \widehat{\mathrm{Cov}}(Y_r, \bar{W}_u)$, which estimates $\Gamma\Sigma_c$; $C_{DD} = \widehat{\mathrm{Cov}}(Y_r, Y_{r'})$ over pairs of a unit's drug rows of different compounds, which estimates $\Gamma\Sigma_c\Gamma^\top$; and $\hat{\Gamma}$, the 2SLS bridge of Table S41. *Transfer readings*: $\rho_{\mathrm{DMSO}} = \operatorname{tr} C_{YW} / \operatorname{tr} C_{WW}$, $\rho_{\mathrm{DD}} = \operatorname{tr} C_{DD} / \operatorname{tr} C_{YW}$, $\hat{\rho}_{\mathrm{tr}} = \operatorname{tr} \hat{\Gamma}/K$ and $\rho_{\mathrm{iv}} = \operatorname{tr}(\hat{\Gamma} C_{WW}) / \operatorname{tr} C_{WW}$. *DMSO-only share* $\operatorname{tr} \Sigma_\phi / \operatorname{tr} \Sigma_c$, in the following forms: $\phi_{\mathrm{tr}} = \hat{\rho}_{\mathrm{tr}}/\rho_{\mathrm{DMSO}} - 1$ (frozen primary); $\phi_{\mathrm{dd}} = \rho_{\mathrm{DD}}/\rho_{\mathrm{DMSO}} - 1$ (the scalar triad, frozen secondary); $\phi_{\mathrm{m}} = \operatorname{tr} C_{WW} / \operatorname{tr} \Sigma_c^{\mathrm{dw}} - 1$ with $\Sigma_c^{\mathrm{dw}}$ the symmetric part of $\hat{\Gamma}^{-1} C_{YW}$ (matrix form, frozen secondary); and $\phi_{\mathrm{ddm}} = \operatorname{tr} C_{WW} / \operatorname{tr}(C_{YW}^\top C_{DD}^{-1} C_{YW}) - 1$ (the matrix triad, added after the first complete run and before the final one; it inverts $C_{DD}$, whose smallest eigenvalue is about a hundredth of its largest). *Need.* With $\Gamma = I$ the whole factor is explained if $\operatorname{tr} \Sigma_\phi / \operatorname{tr} \Sigma_c = 1/\hat{\rho}_{\mathrm{tr}} - 1$; weighted as the matrix forms are, the need is $1/\rho_{\mathrm{iv}} - 1$ (derived after the freeze from the stored leave-one-plate-out fits, not a frozen reading). *Inference and reading* (frozen): the leave-one-plate-out jackknife of Sec. Ext. 5; on the gap, $\phi$ minus the need, inflation cannot explain the whole factor if the gap's upper end is below 0, it can if the gap's interval contains 0 and $\phi$'s lies above 0, and the bound is inconclusive otherwise.

*Results* (Table S36). Under the frozen reading every form is inconclusive. The frozen scalar forms lie close to the need; the matrix forms lie near zero, and against the matched need the gap of the frozen matrix form is negative with an interval that just includes 0, while that of the post hoc matrix triad excludes 0. One deviation from the freeze file, preferring the matrix forms, was decided after the first complete run: with a non-scalar $\hat{\Gamma}$, $\rho_{\mathrm{DMSO}}$ weighs the components by $\Sigma_c$ and $\hat{\rho}_{\mathrm{tr}}$ weighs them equally, so $\phi_{\mathrm{tr}} \neq 0$ even at $\phi = 0$ unless the weightings agree; here the weighted transfer $\rho_{\mathrm{iv}}$ is the lower, which pushes $\phi_{\mathrm{tr}}$ up. For the scalar triad, the Cauchy–Schwarz inequality gives $\operatorname{tr}(\Gamma\Sigma_c\Gamma^\top) \operatorname{tr} \Sigma_c \geq \operatorname{tr}(\Gamma\Sigma_c)^2$, so $\rho_{\mathrm{DD}}$ is at least the $\Sigma_c$-weighted transfer and $\phi_{\mathrm{dd}} \geq 0$ at $\phi = 0$. Weighted alike, $\rho_{\mathrm{DMSO}} - \rho_{\mathrm{iv}}$ =-0.035[-0.201,+0.131], against $-0.133$ $[-0.477, +0.212]$ for $\rho_{\mathrm{DMSO}} - \hat{\rho}_{\mathrm{tr}}$. The plate-state covariance estimated from split DMSO wells, from drug wells against the reading, from drug wells against each other (scalar triad) and from the matrix triad gives reliabilities (trace ratios on the training rows of the development plates with row weights; not the fold-wise $\hat{R}_{\mathrm{well}}$ of Sec. Ext. 6.1) 0.794 [0.687, 0.902], 0.767 [0.631, 0.903], 0.666 [0.493, 0.838] and 0.789 [0.612, 0.965]. Equal unit weights and centring within line and drug–plate component leave every reading inconclusive.

*Plate 13* (descriptive; each plate's contribution to the pooled moments). Plate 13, the one plate whose DMSO wells sit at wells 22/23 rather than 94/95, gives $\rho_{\mathrm{DMSO}} = 1.111$, $\rho_{\mathrm{DD}} = 1.046$ and trace moment 1.013; the other 5 plates give 0.525 to 0.780, 0.627 to 0.933 and 0.676 to 0.889 (pooled: 0.682, 0.816 and 0.810). Its split-well plate variance is the smallest ($\operatorname{tr} C_{WW} = 3.66$ against 5.69 to 15.44) and its reliability the lowest (0.574 against 0.684 to 0.862), so its ratios are the noisiest. Its own DMSO-only shares are negative ($-0.058$ in the scalar triad and $-0.088$ with the trace moment, $\phi_{\mathrm{trm}} = \rho_{\mathrm{trm}}/\rho_{\mathrm{DMSO}} - 1$ with $\rho_{\mathrm{trm}}$ the trace moment of Table S41, against $+0.197$ and $+0.187$ pooled over the others), and the bound refitted without it is where it was ($\phi_{\mathrm{tr}}$ $+0.187$, $\phi_{\mathrm{dd}}$ $+0.194$,

$\phi_{\mathrm{m}}$ $+0.032$, $\phi_{\mathrm{ddm}}$ $+0.004$; need $+0.234$). Transfer readings near 1 on the one plate whose DMSO wells sit elsewhere are what the edge-gain reading of Sec. Ext. 3.1 predicts if those wells are interior; with one plate this is a description, not a test.

**Table S36: Reliability-inflation bound** (development plates; post hoc; leave-one-plate-out jackknife, 95% intervals; definitions in App. J.3). $\phi$: estimated DMSO-only share $\operatorname{tr}\Sigma_\phi / \operatorname{tr}\Sigma_c$. Gap: $\phi$ minus the share that would explain the whole extra shrink factor with $\Gamma = I$, against the scalar need $1/\hat{\rho}_{\mathrm{tr}} - 1 = 0.217$ [-0.258, 0.692] (frozen) or the need matched to the matrix forms, $1/\rho_{\mathrm{iv}} - 1 = 0.381$ [0.092, 0.669] (derived after the freeze). Share: $\log(1 + \phi)/\log(1/\rho_{\mathrm{DMSO}})$, the part of the DMSO deficit that $\phi$ accounts for (0: all transfer, 1: all inflation). Frozen: fixed before the run; post hoc: added after the first complete run. –: not a like-for-like comparison.

| Form | Status | $\phi$ | gap, scalar need | gap, matched need | share |
|---|---|---|---|---|---|
| $\phi_{\mathrm{tr}} = \hat{\rho}_{\mathrm{tr}}/\rho_{\mathrm{DMSO}} - 1$ (scalar) | frozen, primary | $+0.192\,[-0.327, +0.712]$ | $-0.025\,[-0.941, +0.891]$ | – | $+0.472\,[-0.582, +1.526]$ |
| $\phi_{\mathrm{dd}}$ (scalar triad) | frozen, secondary | $+0.193\,[-0.151, +0.538]$ | $-0.024\,[-0.701, +0.654]$ | – | $+0.475\,[-0.042, +0.991]$ |
| $\phi_{\mathrm{m}}$ (matrix) | frozen, secondary | $+0.036\,[-0.200, +0.272]$ | $-0.181\,[-0.820, +0.457]$ | $-0.345\,[-0.731, +0.041]$ | $+0.095\,[-0.612, +0.802]$ |
| $\phi_{\mathrm{ddm}}$ (matrix triad) | post hoc | $+0.007\,[-0.189, +0.203]$ | $-0.210\,[-0.684, +0.265]$ | $-0.373\,[-0.612, -0.135]$ | $+0.020\,[-0.615, +0.654]$ |

*Transfer readings*: $\rho_{\mathrm{DMSO}}$ 0.689 [0.457, 0.921]; $\rho_{\mathrm{iv}}$ 0.724 [0.581, 0.868]; $\hat{\rho}_{\mathrm{tr}}$ 0.822 [0.523, 1.120]; $\rho_{\mathrm{DD}}$ 0.822 [0.653, 0.992]

#### J.4 Replicate plates and well position in detail

Does identify-then-denoise still beat subtraction when drug and well position cancel (replicate plates), and does a well-position stand-in help when they do not (main paper, Sec. 5.1, Other pre-registered tests; App. A.3)?

**Design.** Both tests were pre-registered (pre-registration Addenda B1.1 and B1.10, with an implementation amendment), and their settings were frozen and hashed before any target row was read. Estimators were fitted on the other plates, in a 20-component basis that for the replicate test was fitted without plates 6 and 14 (the basis of the development pairs includes them; Sec. Ext. 6.2). *Replicate plates* (B1.1): 1,706 (drug, dose, line) units of 44 drug clusters and 49 lines observed on plates 6 and 14. On 2026-10-30 we checked that every unit sits at the same well on both plates (1,706/1,706 units; DMSO wells at positions 94/95 on both). Both plates have two valid DMSO wells per unit; 10 of the 1,055 drug wells of the all-plate bench read by the B1.1 run (App. D) failed. *Different positions* (B1.10): 9,321 cross-plate pairs of one drug and line at different wells (3,613 at the same dose; 5,708 at different doses, adjusted by a dose model fitted without the pair; 549 pairs without a dose model were dropped), 23 drug clusters; 2,652 of the pairs come from Adagrasib. Intervals: 2,000 cluster-bootstrap draws with seed 2061 (B1.1) and 2,000 with seed 2061 (B1.10), from each run's `config.yaml`.

**Decisions and predictions.** B1.1: identify-then-denoise minus subtraction $+0.020$ $[-0.080, +0.122]$ (predicted improvement: **not supported**); minus no correction $-0.217$ $[-0.334, -0.074]$ (predicted improvement: held); minus ComBat $-0.005$ $[-0.060, +0.049]$ and minus RUV-III $-0.253$ $[-0.373, -0.121]$ (Holm over the two; we had predicted no clear difference from RUV-III, **not supported**: our port of RUV-III [Molania et al., 2019], with the unwanted factor read from DMSO and all components as controls, scores above no correction). B1.10: D1, position proxy minus identify-then-denoise on the different-position pairs, $-0.088$ $[-0.177, -0.006]$, Holm-level interval $[-0.194, +0.005]$ (predicted improvement: **not supported** after Holm). D2, precision weights instead of the hard filter $n \geq 20$ on the number of cells per well, $-0.0052$ $[-0.0081, -0.0029]$ on the different-position pairs and $+0.0024$ $[+0.0006, +0.0042]$ on the replicate plates: tiny and of opposite sign (predicted no clear difference: **not supported** on the different-position pairs). D3, position proxy minus identify-then-denoise on the replicate plates, $-0.024$ $[-0.041, -0.008]$. **A sign error in our registered rule:** D3 was written “no harm iff the lower bound exceeds $-0.02$”, which tests the wrong tail for a lower-is-better score. Read literally, the rule says “harm not excluded”. Under the sign-consistent reading (upper bound below $+0.02$), the proxy does not hurt; in fact its error is lower. We report both readings.

**Plate 13 and the other subsets.** Plate 13 has its DMSO wells at 22/23 instead of 94/95, and 6,395 of the different-position pairs involve it. Without plate 13 (2,926 pairs, 6 drugs; descriptive), D1 is $-0.113$ $[-0.220, -0.005]$. Without Adagrasib, D1 is $-0.092$ $[-0.187, -0.006]$. The third registered evaluation (on the prediction folds) was deferred because it needs the dynamic model.

#### J.5 Richer corrections: the full catalogue

Do richer corrections improve on identify-then-denoise (main paper, Sec. 5.1, Other pre-registered tests)? On the new plates only the per-component denoisers did, slightly and only through Adagrasib. Below, ‘the Wiener filter’ is identify-then-denoise (the matrix Wiener filter with the free bridge and well-level noise), not denoise only, which is always called the Wiener filter with $\Gamma = I$. For each correction we give the reason we see.

**Neural and kernel bridges and denoisers.** The neural bridge is close to the linear bridge (0.947 vs 0.946), and on the development pairs the kernel and network scores have a higher error than the Wiener filter ($+0.164$ [$+0.141$, $+0.184$], $+0.069$ [$+0.041$, $+0.099$]): with 300 units the network memorises them. Regularising it does not help: a residual network on top of the Wiener score was selected away (zero steps) in every fold, so it equals the Wiener filter on the new plates ($+0.000$ [$+0.000$, $+0.000$]). The reason is mundane: the denoised plate states are close to Gaussian (absolute excess kurtosis below one in 17/20 components on the development plates and 16/20 on the new ones, maximum 1.9), and under a Gaussian prior the Bayes denoiser is linear.

**Per-component denoisers: a gain from regularisation, not nonlinearity.** On the new plates the pre-registered per-component denoisers have a lower error than the Wiener filter (mixture prior $-0.023$ [$-0.034$, $-0.013$]; one-dimensional score nets $-0.019$ [$-0.030$, $-0.008$]; NPMLE $-0.022$ [$-0.033$, $-0.011$]), against our prediction of no difference. But a per-component *Gaussian*, with nothing learned, gives the whole gain ($-0.019$ [$-0.031$, $-0.008$]), and the mixture prior shows no clear difference from it ($-0.004$ [$-0.014$, $+0.005$]; it chose one Gaussian in 70% of the development fits). Without Adagrasib they are close to the Wiener filter ($+0.017$ to $+0.024$). On the development pairs (exploratory) the nonlinear ones also have a lower error than the Wiener filter ($-0.017$ to $-0.012$; 3 intervals below 0), but there the per-component Gaussian does not ($+0.014$ [$-0.007$, $+0.038$]). Our reading (post hoc, untested, and only for the new plates): the full noise matrix of the Wiener filter, pooled within lines, is over-fitted, and dropping its off-diagonal terms regularises it; on the development pairs a gain from the nonlinear priors themselves is not excluded.

**Fusion with fixed effects.** Combining the Wiener estimate with proxy-free fixed effects by inverse-variance weights improved the development pairs ($-0.086$ [$-0.125$, $-0.049$]; exploratory), but the pre-registered prediction on the new plates was **not supported**: no clear difference overall ($+0.010$ [$-0.005$, $+0.024$]) and a higher error on the 237 pairs where fusion acted ($+0.054$ [$+0.011$, $+0.099$]). Reason: the target-free variances are 3.9–14.2 times too small, so the weights over-trust fixed effects, while most new plate pairs share very few connecting drugs.

**A doubly robust (Riesz) correction.** Adding to the bridge a Riesz-representer-weighted residual of the shared drugs [Cui et al., 2024, Chernozhukov et al., 2022] raised the error on the new plates (pre-registered: $+0.034$ [$+0.008$, $+0.061$]; on the 555 pairs where the correction is active $+0.105$ [$+0.058$, $+0.155$]). Reason: the representer is fitted without outcomes, so it never sees how noisy the residuals are; cross-validation drove it to the extremes, either a copy of fixed effects (kernel version, development difference $-0.002$) or a global correction that adds error (linear version).

**The denoiser inside the predictor.** Inside the predictor the denoised plate term did not help (exploratory; App. V); the change also swapped the bridge, so the two effects are confounded.

**Length, not direction.** Every linear DMSO-based correction points the same way (mean cosine with the truth 0.493 for subtraction and every shrink, 0.495 after the Wiener filter; the kernel-score denoiser points worse, Table S35) while fixed effects point better (0.575; App. Fig. S7): shrinking and denoising change how far a correction goes, not where it points. The oracle-length floor along the DMSO direction is 0.562, well below the Wiener estimate’s 0.776, so length is not yet exhausted.

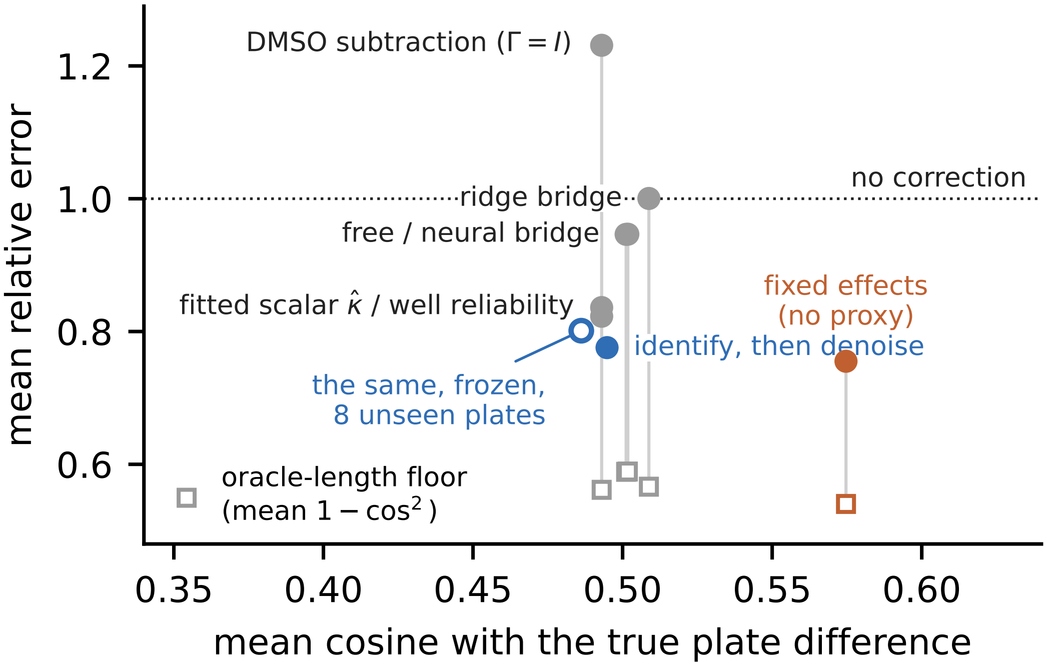


**Figure S7: Direction versus length on the plate pairs** (development pairs, drug means; post hoc). Each point is one correction. Horizontal axis: mean cosine between its predicted plate difference $\hat{D}$ and the observed $D$ (does it point the right way?). Vertical axis: mean relative error (Fig. S2; dotted line: no correction). All linear DMSO-based corrections share one direction (cosine 0.493 for subtraction and every shrinkage), so shrinking and denoising change only how far they go, not where they point; fixed effects point better. Squares: the lowest error each direction allows with the best length, the mean per-pair $1 - \cos^2$ (Prop. S6(i)). Open circle: identify-then-denoise frozen on the 8 new plates. Sources: release groups `e1`, `e1_ceiling`, `e1f`.

### K Plate Pairs under Both Summaries and at the Plate Level (Post Hoc)

Does each Tahoe plate-pair result keep its sign and its resolution when the pairs are pooled (ratio of summed errors) and when plates are the unit (main paper, Sec. 5.1, Fig. 2; every estimator: App. J)? Every reading here is post hoc.

**Plate pairs: detail of Sec. Ext. 6.1 and Sec. Ext. 6.2.** *Subtraction, by set and by drug.* On the development pairs subtraction minus no correction is $+0.231$ $[+0.029, +0.456]$ by drug under the registered summary and $-0.117$ $[-0.265, +0.061]$ under the ratio of summed errors; on the new plates it is $+0.217$ $[+0.127, +0.310]$ by line (registered summary). Dropping the bottom quartile of $\|D_i\|^2$, a diagnostic that conditions on the truth rather than an estimator, gives $-0.121$ $[-0.195, -0.045]$ on the new plates (further trims: App. J). Averaged over pairs (Table S38 gives the registered mean of line means), subtraction's relative error on the new plates is 1.071 for Adagrasib (1,392 pairs), 0.977 for Afatinib (80), 2.799 for Binimetinib (80) and 1.790 for Trametinib (78); the MEK inhibitors (Binimetinib and Trametinib) are also the drugs on which subtraction is worse in the bulk of their pairs (exploratory). Like the plate-level jackknife (App. J), the registered plate-pair bootstrap does not resolve subtraction minus none on the new plates. *Identify-then-denoise on the development pairs.* Fixed effects, which read the plate difference off the other drugs both plates carry and use no proxy, reach 0.755 [0.657, 0.863] and show no clear difference from identify-then-denoise ($+0.021$ $[-0.058, +0.090]$); the fusion (0.690 [0.608, 0.776]) and the per-component nonlinear denoisers (minus Wiener $-0.017$ to $-0.012$) are exploratory on these pairs. *Identify-then-denoise on the new plates, plate level.* Under the ratio of summed errors identify-then-denoise minus none is $-0.305$ $[-0.336, -0.272]$ by line and $-0.305$ $[-0.435, -0.175]$ at the plate level ($p = 0.0009$); every leave-one-plate-out estimate of the gain over no correction has the same sign, and so does every estimate of the gain over subtraction, which is still not resolved (App. J). The exploratory union of both plate sets rejects a scalar $\Gamma$ together with (M1)–(M2) (Sec. Ext. 3.1). Identify-then-denoise on Binimetinib alone: 1.126. An earlier run of the held-out-compound test, made before the validation seal, had also scored validation lines, as registered; the rerun leaves them out (App. V). *The reliability bound.* The frozen scalar triad gives $\phi_{\mathrm{dd}} = +0.193$ and the post hoc matrix triad $\phi_{\mathrm{ddm}} = +0.007$; weighted alike, the transfer is $\rho_{\mathrm{iv}} = \mathrm{tr}(\hat{\Gamma} C_{WW}) / \mathrm{tr}\, C_{WW} = 0.724$ [0.581, 0.868] against $\rho_{\mathrm{DMSO}} = 0.689$ [0.457, 0.921] (difference $-0.035$ [$-0.201$, $+0.131$]), with $C_{WW} = \widehat{\mathrm{Cov}}(W_{u1}, W_{u2})$ the covariance of a unit's two DMSO well means, so the need that matches the matrix forms is $1/\rho_{\mathrm{iv}} - 1 = 0.381$ (App. J.3). *The other-drug part $\nu$.* Over the lines the median ratio of $\|\mathbb{E}_l \nu\|^2$ to the mean squared shift of the line's rows, $\mathrm{mean}_r\, \|Y_r - W_u\|^2$, which also holds drug-specific effects and noise, is 0.034. On all 2250 development pairs the ratio of $\mathbb{E}\|\nu_a - \nu_b\|^2$ to the plate part is 0.099 [$-0.945$, 1.144] (plate jackknife); the value on plates 6 and 14 (0.035) rests on 1667 pairs, and the largest per-plate-pair value (6.126, plates 9–3) on 38 pairs (App. L.2). The median minus none is not resolved on the development plates either. *Replicate and well-position reading.* On plates 6 and 14 identify-then-denoise reaches 0.665 [0.614, 0.730] on the development pairs, and 1.142 [0.938, 1.352] on plates 3, 9, 12 and 13 (App. V). Without plate 13 the DMSO-only share is $+0.187$ in the frozen primary form and $+0.032$ in the matrix form. The replicate test and the development pairs of plates 6 and 14 differ in their rows, basis, weights and truth noise. The replicate units come from the all-plates bench without failed wells, the development pairs from the development bench, which keeps fewer cells per well and line (App. Tables S13 and S20). The basis was fitted without plates 6 and 14 for the replicate test and with them for the development pairs. The replicate test weights drug-cluster means, the development pairs per-drug means. The truths differ in noise (noise ceilings 0.105 and 0.339 [0.304, 0.375]).

**Both summaries and the plate level for every plate-pair result (post hoc).** *What is computed.* For corrections $a, b$ scored on the same pairs $i$, with $\hat{D}_{a,i}, \hat{D}_{b,i}$ their predicted plate differences and $D_i$ the truth (Sec. Ext. 5), the registered summary of the contrast is $\overline{\mathrm{rel}}_a - \overline{\mathrm{rel}}_b$, and its ratio-of-sums counterpart is

$$\mathrm{RoS}_a - \mathrm{RoS}_b = \frac{\sum_i \left( \|\hat{D}_{a,i} - D_i\|^2 - \|\hat{D}_{b,i} - D_i\|^2 \right)}{\sum_i \|D_i\|^2},$$

a pooled difference with no cluster weights; $< 0$ means that $a$ leaves the smaller share of the total plate difference. Its interval takes percentiles over the same cluster resamples as the registered summary (drugs on the development pairs, lines on the new plates, drug clusters (drug base names) on the different-position pairs of Table S3). Its plate-level reading is the leave-one-plate-out jackknife of Sec. Ext. 5 (its $p$, its 95% interval and its MDE), applied to both summaries. The fitted transfers, scalars and noise covariances are held fixed at the values behind the main paper's Fig. 2 and Part I's Table S2. The script also recomputes every value of these contrasts that the paper already printed from other scripts, and finds them equal. Every reading of this paragraph is post hoc. *Not rebuilt*: the per-component and nonlinear denoisers of Sec. Ext. 6.3 and the neural bridge, kernel and network denoisers, for which no per-pair file is stored; and the plate level of the replicate plates: with plates 6 and 14 alone, dropping either leaves no pair (printed n/c: not computable).

*Registered decisions F1–F4 on the new plates* (App. V: identify-then-denoise minus subtraction, minus none, minus $\hat{\kappa}$, minus $\hat{\rho}\hat{R}_{\mathrm{well}}$). Under the ratio of summed errors they are $-0.084$ [$-0.139$, $-0.034$], $-0.305$ [$-0.336$, $-0.272$], $+0.074$ [$+0.052$, $+0.098$] and $+0.074$ [$+0.049$, $+0.102$] by line. So F1 and F2 keep their sign, while for F3 and F4 the comparator has the lower error, an outcome that the registered predictions (improvement or no clear difference) exclude. Holm-adjusted over F1–F4, the nominal (not calibrated) plate-level $p$-values are 0.448, 0.033, 1.000 and 1.000 under the registered summary, and 0.450, 0.0034, 0.108 and 0.180 under the ratio of summed errors: only F2 is resolved, under both. Unadjusted, F3 under the ratio of summed errors has plate-level $p = 0.036$ and F4 $p = 0.090$.

*Table S2 in full* (Table S37). On the new plates every correction of Table S2, the re-estimated plug-in, $\hat{\kappa}$ and $\hat{\rho}\hat{R}_{\mathrm{well}}$ have a lower ratio of summed errors than identify-then-denoise (0.695); only subtraction, identify only and no correction are higher. The registered summary instead gives identify-then-denoise a lower error than the Wiener filter with $\Gamma = I$ and than $\hat{\rho}\hat{R}_{\mathrm{well}}$, no clear difference from $\hat{\rho}_{\mathrm{tr}} \times$Wiener, the frozen plug-in and $\hat{\kappa}$, and a higher error than the median and the re-estimated plug-in. The median's lead ($+0.146$ [$+0.010$, $+0.281$]) and the re-estimated plug-in's lead ($+0.077$ [$+0.026$, $+0.128$]) are resolved at the plate level, and so is the fitted scalar's lead ($p = 0.036$), all without correction for the many columns compared post hoc. On the development pairs both summaries agree on the rows of Table S2 except for the Wiener filter with $\Gamma = I$, which identify-then-denoise beats by drug under the registered summary ($-0.089$ $[-0.130, -0.050]$) but not under the ratio of summed errors ($-0.011$ $[-0.049, +0.022]$); no development contrast of Table S37 is resolved at the plate level under the ratio of summed errors, nor any row of Table S2 under the registered summary.

*By drug on the new plates* (Table S38). Under the registered summary identify-then-denoise has a lower error than subtraction on every drug, each interval excluding $0$. Under the ratio of summed errors its gain over subtraction is near $0$ on Adagrasib ($-0.027$ $[-0.084, +0.026]$) and Afatinib ($-0.008$ $[-0.101, +0.065]$), and large on Binimetinib and Trametinib, where subtraction itself has a ratio of summed errors above $1$ ($2.067$ and $1.421$). On Adagrasib and Afatinib subtraction has a lower error than no correction under the ratio of summed errors ($-0.292$ $[-0.355, -0.224]$ and $-0.365$ $[-0.450, -0.252]$); identify-then-denoise minus none is negative under both summaries on every drug but Binimetinib, and is resolved at the plate level on Adagrasib, Afatinib and Trametinib under both. No per-drug contrast with subtraction is resolved at the plate level.

*Replicate plates and different positions* (Table S39). On the replicate plates the ratio of summed errors puts subtraction ($0.575$) and ComBat ($0.658$) below identify-then-denoise ($0.726$), whereas the registered summary shows no clear difference of identify-then-denoise from either. On the different-position pairs subtraction minus none, $+0.820$ $[+0.341, +1.394]$ under the registered summary, is $-0.094$ $[-0.348, +0.377]$ under the ratio of summed errors. The position proxy's gain over identify-then-denoise (D1 of B1.10) is resolved at the plate level under the ratio of summed errors ($-0.108$ $[-0.152, -0.064]$) but not under the registered summary ($p = 0.064$); on the different-dose pairs it is resolved under both ($-0.125$ $[-0.203, -0.046]$ and $-0.121$ $[-0.167, -0.075]$), on the same-dose pairs under neither. Holm over D1–D3 of B1.10 of the plate-level $p$ (D3 by its bootstrap $p$, as in the revised protocol): $0.128$, $0.340$ and $0.015$ under the registered summary; $0.0004$, $0.914$ and $0.0020$ under the ratio of summed errors. D2 of B1.10 (precision weights in place of the hard filter $n \geq 20$) is $+0.0002$ $[-0.0016, +0.0015]$ under the ratio of summed errors, no clear difference.

*Richer corrections and the held-out compound.* Fusion minus identify-then-denoise is $-0.081$ $[-0.121, -0.044]$ by drug on the development pairs and $+0.000$ $[-0.005, +0.006]$ by line on the new plates under the ratio of summed errors, as under the registered summary ($-0.086$ $[-0.125, -0.049]$, $+0.010$ $[-0.005, +0.024]$); the doubly robust correction minus identify-then-denoise is $-0.002$ $[-0.050, +0.047]$ and $-0.017$ $[-0.031, -0.004]$, against $+0.065$ $[+0.023, +0.113]$ and $+0.034$ $[+0.008, +0.061]$ under the registered summary. None of these contrasts is resolved at the plate level under either summary (new plates, doubly robust: $p = 0.594$ and $0.732$). For the held-out compound (App. V) we also pool the registered per-line gain: the summed squared error of subtraction minus that of the bridge, divided by the summed $\|dY\|^2$ of all rows ($dY$: a row's deviation from its line's cross-plate mean, the target of that test). For bridge dimensions $K = 5$, $10$ and $20$ it is $+0.089$, $+0.072$ and $+0.087$, or $12.2\%$, $9.4\%$ and $10.3\%$ of subtraction's summed error: the bridge stays better than subtraction. No interval or plate-level reading of it can be computed from the stored outputs (n/c), which hold per-line gains only.

**Table S37: Table S2 under the ratio of summed errors** (post hoc). $\mathrm{RoS}$: ratio of summed errors of the row (1 = no correction), with its cluster-bootstrap interval (drugs on the development pairs, lines on the new plates). $\mathrm{IDD} - \mathrm{row}$: identify-then-denoise minus the row, $\mathrm{RoS}_{\mathrm{IDD}} - \mathrm{RoS}_{\mathrm{row}}$ ($< 0$: identify-then-denoise better), same resampling. Plate level: leave-one-plate-out jackknife of that difference (estimate and 95% interval), its $p$ and MDE. $\hat{\kappa}$, $\hat{\rho}\hat{R}_{\mathrm{well}}$: the fitted and the target-free scalar on raw subtraction (Sec. Ext. 6.1), with $\hat{\rho} = \mathrm{tr}\,\hat{\Gamma}/K$ of the fold's free bridge on the development pairs and of the mean of the fold bridges on the new plates (0.817). Registered summary of the rows that Table S2 also has (Wiener, $\hat{\rho}_{\mathrm{tr}}\times$Wiener, plug-in, median): Table S2. [§]Identify only: the free bridge applied to the raw DMSO difference, $\hat{\Gamma}\Delta w$, without the shrink (post hoc, from the same per-pair files; its registered summary is in App. Table S7). –: not applicable (identify-then-denoise minus itself).

| Correction | $\mathrm{RoS}$ | $\mathrm{IDD} - \mathrm{row}$ | plate level | $p$ | MDE |
|---|---|---|---|---|---|
| *Development pairs* | | | | | |
| identify-then-denoise (IDD) | 0.751 [0.680, 0.820] | – | – | – | – |
| no correction | 1 | $-0.249$ [$-0.320$, $-0.180$] | $-0.249$ [$-0.997$, $+0.499$] | 0.431 | 1.015 |
| DMSO subtraction | 0.883 [0.735, 1.061] | $-0.132$ [$-0.275$, $-0.019$] | $-0.132$ [$-0.756$, $+0.492$] | 0.609 | 0.847 |
| Wiener, $\Gamma = I$ | 0.762 [0.672, 0.851] | $-0.011$ [$-0.049$, $+0.022$] | $-0.011$ [$-0.261$, $+0.239$] | 0.915 | 0.340 |
| $\hat{\rho}_{\mathrm{tr}}\times$Wiener | 0.744 [0.665, 0.824] | $+0.007$ [$-0.015$, $+0.026$] | $+0.007$ [$-0.154$, $+0.167$] | 0.920 | 0.218 |
| mixed-model plug-in | 0.716 [0.627, 0.807] | $+0.035$ [$-0.001$, $+0.064$] | $+0.035$ [$-0.126$, $+0.196$] | 0.601 | 0.218 |
| other-drug median ($Z$) | 0.664 [0.555, 0.766] | $+0.087$ [$+0.023$, $+0.154$] | $+0.087$ [$-0.071$, $+0.245$] | 0.217 | 0.214 |
| $\hat{\kappa}\times$DMSO | 0.747 [0.651, 0.843] | $+0.004$ [$-0.042$, $+0.044$] | $+0.004$ [$-0.251$, $+0.260$] | 0.966 | 0.347 |
| $\hat{\rho}\hat{R}_{\mathrm{well}}\times$DMSO | 0.739 [0.647, 0.831] | $+0.012$ [$-0.030$, $+0.050$] | $+0.012$ [$-0.200$, $+0.224$] | 0.887 | 0.288 |
| identify only ($\hat{\Gamma}\Delta w$)[§] | 0.785 [0.682, 0.896] | $-0.034$ [$-0.094$, $+0.014$] | $-0.034$ [$-0.281$, $+0.214$] | 0.742 | 0.337 |
| *New plates* | | | | | |
| identify-then-denoise (IDD) | 0.695 [0.664, 0.728] | – | – | – | – |
| no correction | 1 | $-0.305$ [$-0.336$, $-0.272$] | $-0.305$ [$-0.435$, $-0.175$] | 0.0009 | 0.179 |
| DMSO subtraction | 0.779 [0.714, 0.849] | $-0.084$ [$-0.139$, $-0.034$] | $-0.084$ [$-0.330$, $+0.163$] | 0.450 | 0.340 |
| Wiener, $\Gamma = I$ | 0.646 [0.610, 0.686] | $+0.049$ [$+0.033$, $+0.064$] | $+0.049$ [$-0.025$, $+0.123$] | 0.162 | 0.102 |
| $\hat{\rho}_{\mathrm{tr}}\times$Wiener | 0.654 [0.621, 0.689] | $+0.041$ [$+0.030$, $+0.051$] | $+0.041$ [$-0.003$, $+0.084$] | 0.062 | 0.060 |
| mixed-model plug-in | 0.644 [0.603, 0.686] | $+0.052$ [$+0.032$, $+0.073$] | $+0.052$ [$-0.001$, $+0.105$] | 0.055 | 0.073 |
| re-estimated on the new plates | 0.618 [0.586, 0.653] | $+0.077$ [$+0.060$, $+0.092$] | $+0.077$ [$+0.026$, $+0.128$] | 0.0091 | 0.070 |
| other-drug median ($Z$) | 0.550 [0.513, 0.592] | $+0.146$ [$+0.116$, $+0.173$] | $+0.146$ [$+0.010$, $+0.281$] | 0.038 | 0.186 |
| $\hat{\kappa}\times$DMSO (F3) | 0.621 [0.580, 0.663] | $+0.074$ [$+0.052$, $+0.098$] | $+0.074$ [$+0.006$, $+0.142$] | 0.036 | 0.093 |
| $\hat{\rho}\hat{R}_{\mathrm{well}}\times$DMSO (F4) | 0.621 [0.576, 0.666] | $+0.074$ [$+0.049$, $+0.102$] | $+0.074$ [$-0.015$, $+0.164$] | 0.090 | 0.123 |
| identify only ($\hat{\Gamma}\Delta w$)[§] | 0.715 [0.664, 0.770] | $-0.019$ [$-0.054$, $+0.014$] | $-0.019$ [$-0.128$, $+0.089$] | 0.685 | 0.149 |

**Table S38: New plates by drug under both summaries** (post hoc; exploratory). Top: level of each correction, registered summary $\overline{\mathrm{rel}}$ (mean of line means) and $\mathrm{RoS}$, 95% line-bootstrap intervals. Bottom: paired differences under both summaries with their leave-one-plate-out $p$ (the registered-summary $p$ is that of the mean of line means). Pairs: Adagrasib 1,392, Afatinib 80, Binimetinib 80, Trametinib 78. IDD: identify-then-denoise.

| Level | subtraction, $\overline{\mathrm{rel}}$ | subtraction, $\mathrm{RoS}$ | IDD, $\overline{\mathrm{rel}}$ | IDD, $\mathrm{RoS}$ |
|---|---|---|---|---|
| Adagrasib | 1.073 [0.995, 1.151] | 0.708 [0.645, 0.776] | 0.774 [0.747, 0.800] | 0.681 [0.651, 0.712] |
| Afatinib | 0.977 [0.792, 1.215] | 0.635 [0.550, 0.748] | 0.669 [0.615, 0.727] | 0.627 [0.577, 0.680] |
| Binimetinib | 2.799 [2.301, 3.439] | 2.067 [1.779, 2.430] | 1.126 [1.033, 1.221] | 1.015 [0.952, 1.081] |
| Trametinib | 1.790 [1.501, 2.103] | 1.421 [1.177, 1.667] | 0.874 [0.808, 0.943] | 0.841 [0.781, 0.905] |

| Difference | $\overline{\mathrm{rel}}$ | plate $p$ | $\mathrm{RoS}$ | plate $p$ |
|---|---|---|---|---|
| *IDD − subtraction* | | | | |
| Adagrasib | $-0.299$ [$-0.363$, $-0.234$] | 0.062 | $-0.027$ [$-0.084$, $+0.026$] | 0.806 |
| Afatinib | $-0.308$ [$-0.503$, $-0.152$] | 0.548 | $-0.008$ [$-0.101$, $+0.065$] | 0.974 |
| Binimetinib | $-1.673$ [$-2.232$, $-1.231$] | 0.564 | $-1.052$ [$-1.379$, $-0.802$] | 0.647 |
| Trametinib | $-0.916$ [$-1.210$, $-0.663$] | 0.578 | $-0.580$ [$-0.793$, $-0.383$] | 0.667 |
| *IDD − no correction* | | | | |
| Adagrasib | $-0.226$ [$-0.253$, $-0.200$] | 0.0029 | $-0.319$ [$-0.349$, $-0.288$] | 0.0007 |
| Afatinib | $-0.331$ [$-0.385$, $-0.273$] | 0.021 | $-0.373$ [$-0.423$, $-0.320$] | 0.0061 |
| Binimetinib | $+0.126$ [$+0.033$, $+0.221$] | 0.794 | $+0.015$ [$-0.048$, $+0.081$] | 0.970 |
| Trametinib | $-0.126$ [$-0.192$, $-0.057$] | 0.024 | $-0.159$ [$-0.219$, $-0.095$] | 0.029 |
| *subtraction − no correction* | | | | |
| Adagrasib | $+0.073$ [$-0.005$, $+0.151$] | 0.686 | $-0.292$ [$-0.355$, $-0.224$] | 0.080 |
| Afatinib | $-0.023$ [$-0.208$, $+0.215$] | 0.969 | $-0.365$ [$-0.450$, $-0.252$] | 0.297 |
| Binimetinib | $+1.799$ [$+1.301$, $+2.439$] | 0.594 | $+1.067$ [$+0.779$, $+1.430$] | 0.692 |
| Trametinib | $+0.790$ [$+0.501$, $+1.103$] | 0.635 | $+0.421$ [$+0.177$, $+0.667$] | 0.745 |

**Table S39: Table S3 under the ratio of summed errors, with plate-level readings** (post hoc; companion of the pre-registered Table S3). Top: $\mathrm{RoS}$ of each correction with its drug-cluster bootstrap interval (same resamples as Table S3); different positions: all 9,321 pairs (each truth dose-adjusted), the different-dose pairs (whose truth relies on the dose model), the same-dose pairs and the pairs without plate 13 (descriptive). Bottom: paired differences, registered summary $\overline{\mathrm{rel}}$ (as in Table S3 and App. J.4) and $\mathrm{RoS}$, each with its leave-one-plate-out $p$; on the replicate plates no plate-level reading can be computed (n/c). IDD: identify-then-denoise with the noise model of Table S3 (on the different-position pairs with precision weights, as decision D1). Registered-summary intervals: drug-cluster bootstrap, as in Table S3. D2 of B1.10, precision weights − hard filter: identify-then-denoise with every row weighted by $n/(n + n_0)$ and failed wells dropped, minus the same estimator fitted at unit weight on the rows that pass the registered cell-count filter. ¶Location-only ComBat fitted on all rows (post hoc, revision protocol R2.e; levels in Table S3). DMSO $z$-normalisation and RUVs (Table S3): ratio of summed errors not computed here. –: not run on these pairs; the registered ComBat and RUV-III belong to the replicate test (B1.1) only.

| | replicate | different positions | |
|---|---|---|---|
| $\mathrm{RoS}$ | plates | all pairs | different doses |
| No correction | 1.000 [1.000, 1.000] | 1.000 [1.000, 1.000] | 1.000 [1.000, 1.000] |
| DMSO subtraction | 0.575 [0.497, 0.674] | 0.906 [0.652, 1.377] | 0.920 [0.639, 1.387] |
| ComBat | 0.658 [0.609, 0.705] | – | – |
| RUV-III, latent port | 1.000 [0.982, 1.022] | – | – |
| IDD | 0.726 [0.645, 0.799] | 0.796 [0.663, 1.033] | 0.821 [0.680, 1.044] |
| + well-position proxy | 0.686 [0.615, 0.753] | 0.688 [0.580, 0.885] | 0.700 [0.585, 0.885] |

| | different positions | |
|---|---|---|
| $\mathrm{RoS}$ | same dose | without plate 13 |
| No correction | 1.000 [1.000, 1.000] | 1.000 [1.000, 1.000] |
| DMSO subtraction | 0.848 [0.704, 1.373] | 0.545 [0.396, 0.899] |
| IDD | 0.694 [0.606, 0.967] | 0.614 [0.515, 0.816] |
| + well-position proxy | 0.639 [0.563, 0.894] | 0.516 [0.459, 0.599] |

| Difference | $\overline{\mathrm{rel}}$ | plate $p$ | $\mathrm{RoS}$ | plate $p$ |
|---|---|---|---|---|
| *Replicate plates (same well)* | | | | |
| IDD − subtraction (B1.1, first decision) | +0.020 [−0.080, +0.122] | n/c | +0.151 [+0.033, +0.244] | n/c |
| IDD − no correction (B1.1, second decision) | −0.217 [−0.334, −0.074] | n/c | −0.274 [−0.355, −0.201] | n/c |
| IDD − ComBat | −0.005 [−0.060, +0.049] | n/c | +0.067 [+0.011, +0.118] | n/c |
| IDD − RUV-III | −0.253 [−0.373, −0.121] | n/c | −0.275 [−0.371, −0.189] | n/c |
| subtraction − no correction | −0.237 [−0.384, −0.050] | n/c | −0.425 [−0.503, −0.326] | n/c |
| position proxy − IDD (D3 of B1.10) | −0.024 [−0.041, −0.008] | n/c | −0.040 [−0.054, −0.022] | n/c |
| *Different positions, all pairs* | | | | |
| position proxy − IDD (D1 of B1.10) | −0.088 [−0.177, −0.006] | 0.064 | −0.108 [−0.212, −0.036] | 0.0001 |
| precision weights − hard filter (D2 of B1.10) | −0.0052 [−0.0081, −0.0029] | 0.340 | +0.0002 [−0.0016, +0.0015] | 0.914 |
| subtraction − no correction | +0.820 [+0.341, +1.394] | 0.308 | −0.094 [−0.348, +0.377] | 0.800 |
| IDD − no correction | +0.138 [−0.068, +0.369] | 0.725 | −0.204 [−0.337, +0.033] | 0.300 |
| IDD − subtraction | −0.682 [−1.047, −0.375] | 0.116 | −0.110 [−0.374, +0.032] | 0.555 |
| IDD − ComBat, location only¶ | +0.153 [+0.004, +0.312] | 0.660 | −0.046 [−0.118, +0.083] | 0.694 |
| *Different positions, different-dose pairs* | | | | |
| position proxy − IDD | −0.125 [−0.220, −0.041] | 0.0044 | −0.121 [−0.226, −0.041] | 0.0001 |
| subtraction − no correction | +0.810 [+0.254, +1.466] | 0.414 | −0.080 [−0.361, +0.387] | 0.846 |
| IDD − no correction | +0.133 [−0.086, +0.383] | 0.754 | −0.179 [−0.320, +0.044] | 0.374 |
| IDD − subtraction | −0.678 [−1.124, −0.312] | 0.246 | −0.099 [−0.370, +0.069] | 0.650 |
| *Different positions, same-dose pairs* | | | | |
| position proxy − IDD | +0.006 [−0.090, +0.096] | 0.894 | −0.054 [−0.137, −0.001] | 0.247 |
| subtraction − no correction | +0.900 [+0.478, +1.403] | 0.030 | −0.152 [−0.296, +0.373] | 0.500 |
| IDD − no correction | +0.160 [−0.061, +0.394] | 0.739 | −0.306 [−0.394, −0.033] | 0.204 |
| IDD − subtraction | −0.740 [−1.063, −0.473] | 0.103 | −0.155 [−0.435, −0.070] | 0.062 |
| *Different positions, without plate 13 (descriptive)* | | | | |
| position proxy − IDD | −0.113 [−0.220, −0.005] | 0.191 | −0.098 [−0.227, −0.029] | 0.074 |
| subtraction − no correction | −0.010 [−0.313, +0.356] | 0.974 | −0.455 [−0.604, −0.101] | 0.024 |
| IDD − no correction | −0.268 [−0.427, −0.103] | 0.028 | −0.386 [−0.485, −0.184] | 0.0003 |
| IDD − subtraction | −0.258 [−0.608, +0.013] | 0.380 | +0.069 [−0.194, +0.183] | 0.625 |
| IDD − ComBat, location only¶ | −0.178 [−0.343, −0.045] | 0.073 | −0.159 [−0.241, −0.071] | 0.0011 |

### L The Transfer: Test of $\Gamma = I$ and Instrument Diagnostics

Does the plate move drug wells as far as DMSO wells, and is the instrument strong and clean enough to tell (main paper, Sec. 5.2)? This appendix gives the roles of the screen's quantities, the test of $\Gamma = I$ with plates as clusters, every diagnostic of Table S41 and the size of the drug signal inside the instrument, all of which App. A.4 summarises; the class-excluded instrument and the drug-placement check are in App. M.

#### L.1 The screen's quantities, the bridge and the test of $\Gamma = I$

Table S40 lists the role of each quantity in Fig. S1.

**Table S40: Roles of the screen's quantities in the proximal reading of the bridge** (Sec. Ext. 3.1); the method itself estimates the transfer as a plate-level bias, and this reading is only approximate here, because the instrument is built from outcomes (App. E).

| Role in the proximal reading | In the screen | Why it fits |
| --- | --- | --- |
| treatment $A$ | the drug $d$ | each drug sits on about one plate: drug and plate are confounded |
| outcome $Y$ | treated-well mean $Y_r$ | the quantity to predict |
| unmeasured confounder $U$ | plate state $c_u$ (the plate label is recorded, its effect is not) | the plate is the confounder (it fixes the drug by design); its unmeasured state $c_u$ shifts every well of the plate; adjusting for $c_u$ would block the back-door path $d \leftarrow \text{plate} \rightarrow c_u \rightarrow Y$ and suffices up to position effects ((P0): the well position stays outside $U$) |
| negative-control outcome $W$ | same-plate DMSO mean $W_u$ | moved by the plate, not by the drug |
| negative-control exposure (instrument) $Z$ | median of the *other* drugs' line-centred means on the unit, $Z_{u,-d}$ | also carries the plate; not built from shifts against $W_u$ (checked in the code); a deterministic function of the other drug wells' outcomes, $Z_{u,-d} = \Lambda c_u + \nu_{u,-d}$, so it also carries the other drugs' effects $\tau_{d'l}$ (in $\nu_{u,-d}$): exclusion fails, and $\hat{\Gamma}$ is right only as far as $\nu_{u,-d}$ is uncorrelated with the row's own effect $\tau_{dl}$, condition (M2) of the main paper (Secs. 3 and 5.2; App. M) |

**The conditions, in words.** Their exact statements are in Sec. Ext. 3.1; App. F gives the formal assumptions, the identification theorem (Theorem S4) and a crosswalk between the labels of the main text, App. F and App. N. (P0) Latent exchangeability: given the plate state and the line, which drug a well received is unrelated to its potential outcomes; it holds only up to well-position effects, which stay outside $U$. The plates are 96-well plates [Zhang et al., 2025], and the DMSO wells sit at well indices 94/95 (plate 13: 22/23); no public well map gives a well's row and column. If the index counts wells row by row or column by column, indices 94/95 lie in the last row or column, at the plate edge, where cell-based assays show evaporation and seeding effects [Lundholt et al., 2003]. Edge wells allow readings that compete with reading $\hat{\Gamma}$ as a transfer from DMSO wells to drug wells. (a) An edge term of the DMSO wells that varies from plate to plate but is unrelated to the plate state $c_u$ is the DMSO-only term $\phi_u$ of App. G: it leaves $\hat{\Gamma}$ unchanged but enters the split-well estimate of $\Sigma_c$, so the reliability is overstated (Sec. Ext. 3.3). (b) Suppose instead that the edge DMSO wells take up the plate state of the interior wells, $c_u^{\text{int}}$, with a gain $\gamma_{\text{e}}$ ($\gamma_{\text{e}} > 1$ if edge wells respond more). Then $W_u = m_l + \gamma_{\text{e}} c_u^{\text{int}} + e_u$ and $Y_r = m_l + \tau_{dl} + \Gamma_{\text{int}} c_u^{\text{int}} + \varepsilon_r$, with $\Gamma_{\text{int}}$ the transfer between interior wells. Writing $c_u = \gamma_{\text{e}} c_u^{\text{int}}$ satisfies Eq. (S1) with $\Gamma = \Gamma_{\text{int}}/\gamma_{\text{e}}$, and that is what the instrument estimates (Sec. Ext. 3.1, “What $\hat{\Gamma}$ compares”). Then $\hat{\rho} < 1$ can measure edge against interior position rather than drug against DMSO: $\Gamma_{\text{int}} = I$ with $\gamma_{\text{e}} = 1/\hat{\rho}_{\text{2SLS}}$ reproduces the estimate. Either reading competes with the extra shrink factor $\hat{\rho}_{\text{tr}}$ of Table S2, and both are conditional: no public well map places the wells, and the screen has no DMSO wells known to be interior. Plate 13, the only plate with DMSO at other indices, is the one descriptive contrast (App. J.3): its per-plate transfer readings are near 1 ($\rho_{\text{DMSO}} = 1.111$ against 0.525 to 0.780 on the other development plates), as reading (b) predicts if wells 22/23 are interior. Its split-well reliability is the lowest (0.574 against 0.815 pooled over the other plates), and leaving it out leaves the estimated DMSO-only share $\operatorname{tr} \Sigma_\phi / \operatorname{tr} \Sigma_c$ where it was (frozen primary form $+0.187$ against $+0.192$ with it; matrix form $+0.032$ against $+0.036$), so plate 13 is not the source of a DMSO-only term (reading (a)). One plate, with the smallest plate variance of the development plates, is a description, not a test, and the drugs least distinct from DMSO point the other way (instrument check (iii) below). The remedy is a layout one, not a better estimator: control wells scattered over the plate, interior positions included [Mpindi et al., 2015, Lundholt et al., 2003], so that $\Gamma$ can be read as a transfer between sample types. (P1) DMSO wells are not affected by the drug: true by design. (P2) The other drugs relate to this drug's wells only through the plate: $Z_{u,-d}$ is unrelated to $\varepsilon_r$ and $e_u$ given $c_u$; its exclusion part fails in the pooled moments, because $Z$ is built from the other drugs' outcomes (App. E), so only the moment versions (M1)–(M3) are used. (P3) Completeness: each plate carries enough other drugs to “see” every direction of the plate state ($\Lambda$ of full column rank in the linear case). (P4) A transfer shared by all drugs: each drug meets essentially one plate, so identification borrows across drugs through a single $\Gamma$. The linear bridge (S5) uses moment versions: (M1) the instrument is uncorrelated with the reading noise $e_u$ and the well noise $\varepsilon_r$; (M2) it is uncorrelated with the row's drug effect $\tau_{dl}$, the pooling condition that (P4) needs; (M3) $\mathrm{Cov}(w_u, Z_{u,-d})$ is invertible.

**The bridge and the $\Gamma = I$ test.** The neural bridge replaces $h$ by a set encoder over the unit's DMSO cells, fitted by the kernel maximum-moment restriction [Zhang et al., 2023, Mastouri et al., 2021] (App. V). “Just subtract DMSO” is $\Gamma = I$. A centred bootstrap of $\|\hat{\Gamma} - I\|_F$ that resamples drugs gives $p \leq 0.002$ (the floor of its draws; mean diagonal of $\hat{\Gamma} - I$ $-0.184$ $[-0.264, -0.112]$), but rows of one plate share its state, so the test we report is clustered at the plate. It concerns the scalar family $\Gamma = \rho I$ and runs as follows. (i) *Design.* The training drug rows of one plate set (development, new, or their exploratory union), in the $K$ bridge coordinates, stacked as $\tilde{Y}, \tilde{W}, \tilde{Z} \in \mathbb{R}^{n \times K}$: the outcomes, DMSO readings and instruments centred within the line (or, as a variant, within line and connected component of the drug–plate graph). $\tilde{Z}_\perp = \tilde{Z}(\tilde{Z}^\top \tilde{Z})^{-1/2}$ has orthonormal columns, and $\tilde{z}_{\perp,r}$, $\tilde{y}_r$, $\tilde{w}_r$ are the rows. (ii) *Statistic.* Under $H_0 : \Gamma = \rho I$ the residual shift is $\tilde{S}_r - (\rho - 1)\tilde{w}_r = \tilde{y}_r - \rho \tilde{w}_r$. Plate $q$ contributes the $K \times K$ score $S_q(\rho) = \sum_{r \in q} \tilde{z}_{\perp,r}(\tilde{y}_r - \rho \tilde{w}_r)^\top$, and

$$T(\rho) = \left\| \sum_q S_q(\rho) \right\|_F^2 = \left\| (\tilde{Z}^\top \tilde{Z})^{-1/2} \tilde{Z}^\top (\tilde{Y} - \rho \tilde{W}) \right\|_F^2,$$

an Anderson–Rubin-type statistic [Anderson and Rubin, 1949], not studentised. Its null distribution does not involve the first stage, so the test stays valid however weak the instrument, asymptotically in the number of plates. $\Gamma = I$ is $\rho = 1$. (iii) *Null distribution.* A restricted wild cluster bootstrap [Cameron et al., 2008, MacKinnon and Webb, 2017]: the scores are formed under $H_0$ and each plate's score is multiplied by one weight, $T^*(\rho) = \| \sum_q v_q S_q(\rho) \|_F^2$. The weights $v_q$ follow Webb's distribution, $\pm\sqrt{1/2}$, $\pm 1$, $\pm\sqrt{3/2}$ with probability $1/6$ each, which has many more distinct patterns than Rademacher signs when clusters are few [Webb, 2023]. (iv) *Enumeration or draws.* When the number of weight patterns, $6^{N_{\mathrm{pl}}}$, is at most 50,000, every pattern is enumerated: the development plates ($N_{\mathrm{pl}} = 6$). Otherwise 9,999 patterns are drawn at random (seed 2061): the new plates ($N_{\mathrm{pl}} = 8$) and the union ($N_{\mathrm{pl}} = 14$). (v) *p-value and its floor.* Enumerated, $p$ is the share of patterns with $T^* \geq T$ (ties included); the constant patterns $v = c\mathbf{1}$ with $|c| \geq 1$, 4 of the $6^{N_{\mathrm{pl}}}$, always reach $T$, so $p \geq 4/6^{N_{\mathrm{pl}}}$. Drawn, $p = (1 + \#\{T^* \geq T\})/(1 + B)$ with $B$ the number of draws, so $p \geq 1/(1 + B)$. A $p$ at its floor is printed as “$\leq$”. (vi) *Scalar confidence set.* The 95% set collects the grid values of $\rho$ that the test does not reject; the grid runs from $-2$ to 4 in steps of 0.005, and every $\rho$ uses the same weight patterns ($T$ and $T^*$ are quadratics in $\rho$). We report its hull, marked “open” where it reaches a grid end and “empty” when no grid value is accepted. $\hat{\rho}_{\mathrm{2SLS}} = \mathrm{tr}(\tilde{W}^\top P_{\tilde{Z}} \tilde{Y}) / \mathrm{tr}(\tilde{W}^\top P_{\tilde{Z}} \tilde{W})$, with $P_{\tilde{Z}}$ the projection on the instruments, minimises $T(\rho)$. (vii) *Size.* Not verified at this design. A Monte Carlo study of the test's size exists only for a simulation model of the screen that failed its registered predictive checks against the development bench (its first stage is weaker than the bench's); by the registered rule its sizes are not used. The unit- and drug-clustered $p$-values of Table S41 are of unknown size and ignore the shared plate state. Webb's weights were proposed for few clusters [Webb, 2023], but with as few as 6 or 8 plates of unequal size a wild cluster bootstrap can still reject too often or too rarely [MacKinnon and Webb, 2017], and we have not measured how it behaves here. Its power is bounded, and the set of accepted $\rho$ need not be an interval: open sets, disjoint pieces or a set that excludes the estimate (Table S41) reflect this, not information about $\rho$. Line centring pools all plates of a line, so the plate scores are not independent either.

**What the diagnostics show (Table S41; the plate-clustered test of $\Gamma = I$ registered on each plate set, on the new plates before any test was computed there; the other new-plate readings post hoc; the union exploratory).** Clustered at the plate, $\Gamma = I$ is not rejected within either plate set ($p = 0.146$, $0.089$), and the scalar sets are wide, so “inconclusive” does not mean that $\Gamma = I$ holds. The $p$ at $\rho = 1$ tests $\Gamma = I$ as a restriction on the whole matrix (under $\Gamma = I$ the shift $\tilde{Y} - \tilde{W}$

is uncorrelated with every instrument), not only within the scalar family; the scalar family matters only for the set. That set depends on the centring: the development set [0.585, 1.540] is that of line centring, and centred within line and drug–plate component it becomes the whole grid, [-2.000, 4.000] (open below, open above). The test at $\rho = 1$ spends its power on all $K^2$ restrictions at once.

**One-restriction readings (post hoc).** A one-restriction reading tests one: under $\Gamma = I$ each ratio of Table S41's one-restriction block ($\rho_{\mathrm{2SLS}}$, the trace moment, $\rho_{\mathrm{iv}}$, $\rho_{\mathrm{DD}}$, $\hat{\rho}_{\mathrm{tr}}$; definitions in App. J.3) equals 1 whether or not $\Gamma$ is scalar, so a leave-one-plate-out jackknife of it tests a necessary condition of $\Gamma = I$. Read post hoc on the development plates, $\hat{\rho}_{\mathrm{2SLS}}$, the trace moment, $\rho_{\mathrm{iv}}$ and $\rho_{\mathrm{DD}}$ lie below 1 and every leave-one-plate-out fit of $\hat{\rho}_{\mathrm{2SLS}}$ and of the trace moment does too, while $\hat{\rho}_{\mathrm{tr}}$ is not resolved. On the 8 new plates (post hoc, computed after the development reading; 24,015 rows), $\hat{\rho}_{\mathrm{2SLS}} = 0.727$ [0.501, 0.953]($p = 0.025$ against 1) and every leave-one-plate-out fit lies below 1 (8/8 fits, range 0.645 to 0.767), so the development point estimate recurs on plates that it did not use; the trace moment (0.854 [0.634, 1.073], $p = 0.159$) and $\hat{\rho}_{\mathrm{tr}}$ (0.874 [0.701, 1.047], $p = 0.129$) are not resolved there, as $\hat{\rho}_{\mathrm{tr}}$ is not on the development plates; $\rho_{\mathrm{iv}}$ and $\rho_{\mathrm{DD}}$ were not computed on the new plates.

**Size and calibration of this jackknife (post hoc).** A null simulation of the row-level estimator with plate clusters (each plate's contribution perturbed by a plate effect or not, with Gaussian noise or sign-flipped unit scores; 20,000 replicates per scenario) gives the jackknife test of $\hat{\rho}_{\mathrm{2SLS}}$ at the nominal level of the 95% interval a size of 0.054–0.062 on the 6 development plates and 0.044–0.064 on the 8 new plates. Calibrated against that null (the share of null replicates with a $p$ at most the observed one, in the worst scenario), the $p$-values become 0.0092 (development) and 0.034 (new plates) for $\hat{\rho}_{\mathrm{2SLS}}$, 0.032 and 0.174 for the trace moment, and 0.205 and 0.137 for $\hat{\rho}_{\mathrm{tr}}$. None of these readings was designated primary before the new-plate run (the run's frozen settings list them side by side), so we also give Holm's adjustment over the readings with a calibrated $p$: 0.103 for $\hat{\rho}_{\mathrm{2SLS}}$, 0.274 for the trace moment and 0.274 for $\hat{\rho}_{\mathrm{tr}}$ on the new plates, and 0.028, 0.064 and 0.205 on the development plates, where $\rho_{\mathrm{iv}}$ and $\rho_{\mathrm{DD}}$, not calibrated, also lie below 1. The larger sizes found for the plate-pair contrasts at 6 plates (Sec. Ext. 5) therefore do not carry over to this estimator. Line centring still pools the plates of a line, and the registered decision rule of R2.0 reads $\Gamma = I$ through the test above, so this is a post hoc lead, not a rejection.

**Unit and drug clustering, and the DMSO placebo.** Clustered by unit or drug, every test rejects. The DMSO placebo takes one DMSO well of a unit as the target and the other as the reading; its true transfer is $\Gamma = I$ only if the two DMSO positions load the plate state equally, which is an assumption. Equal loadings ($\hat{a}$, $\hat{b}$: the slopes of the two DMSO wells on the instrument's target; Table S41) are rejected under unit clustering ($\hat{a} - \hat{b} = +0.246$, $p \leq 0.0001$) and not under plate clustering ($p = 0.321$), so the placebo's rejection under unit clustering ($p \leq 0.0001$; plate clustering $p = 0.333$) shows either that unit clustering rejects too often or that the two DMSO positions differ, and the 6 development plates cannot tell which. A post hoc check (exploratory) draws which DMSO well is the target independently on each development plate and runs all $2^6$ orders: the plate-clustered test at $\Gamma = I$ rejects in 0/64 orders ($p$ 0.096–0.452), the unit-clustered test in 64/64 ($p \leq 0.0001$, its floor, in every order). The unit-level rejection therefore does not depend on which well is the target, but it does not separate a pair of readings, each of which predicts a unit-level rejection in every order. In the first, well contrasts shared within a plate correlate the unit scores of that plate, which unit clustering ignores. In the second, the two DMSO positions load the plate state differently by a fixed amount, so the mean score has one sign across a plate's units whichever well is the target; a random order only flips that sign between plates. The plate-clustered equal-loadings test ($p = 0.321$) does not detect a fixed difference. The per-plate signs of $\hat{a} - \hat{b}$ separate the readings (post hoc; each plate's share of the pooled statistic, with the pooled first stage): a fixed difference gives one sign on every plate. On the development plates the signs are $-{+}{+}{+}{+}-$ in plate order (4 positive, 2 negative; exact two-sided sign test $p = 0.688$, where the smallest attainable $p$ at 6 plates is $2^{1-6}$). Centred within line and component they are $-{+}{+}{+}{+}{+}$ (5 positive, $p = 0.219$), but under that centring plates 6 and 14 are mirror images by construction (their units share centring groups that hold one unit of each plate), so the count overstates the number of independent plates. On the 8 new plates the signs are $-{-}{-}{+}{+}{-}{+}{+}$ (4 positive, 4 negative; $p = 1.000$), the pooled contrast is $-0.054$ (plate-clustered $p = 0.584$, unit-clustered $p = 0.119$, so there not even unit clustering rejects), and over both plate sets the signs are 8 positive and 6 negative ($p = 0.791$). Mixed signs show no fixed loading difference of the two DMSO positions at the plate level, which favours the first reading; a difference too small for this handful of plates to resolve is not excluded. Swapping the target on every plate at once leaves the statistic unchanged, so the $2^6$ orders give $2^{6-1}$ distinct statistics, which are not independent replicates; the absence of plate-clustered rejections is only a weak check of that test's size.

**First stage.** The first stage is strong under both clusterings: the plate-clustered rank test rejects a rank-deficient first stage on each set.

**The union of all plates and one scalar per plate set (exploratory).** On the union, every scalar is rejected under line centring and under centring within line and plate set. One scalar per plate set is rejected at its own estimates ($p = 0.031$ at $\hat{\delta}$). Since $\hat{\rho}_{\mathrm{2SLS}}$ minimises $T$, a rejection at the estimates rejects the over-identifying restrictions, a scalar $\Gamma$ in each set together with (M1)–(M2), as a whole, not a value of $\rho$ and not whether $\rho$ is shared. The printed set of $\delta = \rho_{\mathrm{dev}} - \rho_{\mathrm{new}}$ ([-0.335, -0.065]) is computed with $\rho_{\mathrm{dev}}$ held at its estimate and excludes $\hat{\delta}$: it is not a valid confidence set for $\delta$, and the comparison does not locate a difference between $\rho_{\mathrm{dev}}$ and $\rho_{\mathrm{new}}$. What remains is either a transfer that is not a multiple of $I$ or other-drug effects in $Z$ that depend on dose or drug class, which breaks (M2) (App. M documents the class route); the design cannot tell which.

**Transport to the new plates.** On the new plates the frozen development bridge is not rejected ($p = 0.116$).

**Why $\hat{\rho}_{\mathrm{tr}}$ differs between tables.** The development $\hat{\rho}_{\mathrm{tr}}$ has a different value in other tables: 0.817 is the trace of the frozen bridge that the plate-pair estimators use and that is carried to the new plates (the mean of the cross-fitted fold bridges, each fitted without its fold's drugs), and 0.822 is that of this table's single 2SLS fit on all development training rows.

**Further checks of the instrument.** Further computed checks of the instrument (Table S41, line centring, plate clusters). (i) The plate-label permutation null rebuilds every row's instrument from the same line on another plate and recomputes $T(1)$ over plate orders: $p = 0.375$ (development, all orders), 0.169 (new plates, all orders) and 0.017 (union, 9,999 random orders). (ii) Rebuilt without salt twins and fingerprint analogues (Morgan fingerprints, Tanimoto similarity $\geq$0.8; 372 rows change their instrument), the instrument gives the same development reading: $\hat{\rho}_{\mathrm{2SLS}} = 0.719$, $p = 0.146$, set [0.585, 1.540]. (iii) On the drugs in the lowest tenth of the activity score of the revision protocol (31 drugs, 1,140 rows on 5 plates; descriptive), whose wells differ least from DMSO wells, $\hat{\rho}_{\mathrm{2SLS}} = 0.922$, $p = 0.136$ and the set is [0.445, 1.415]. An edge gain of the DMSO wells (reading (b) above) would scale every drug alike, so these drugs would show about the all-drug $\hat{\rho}$; their estimate lies closer to 1, though their set ([0.445, 1.415]) also contains the all-drug estimate; this leans toward a transfer, or other-drug effects in $Z$, that depend on drug activity, which would strain (P4) or (M2). The set is wide, and plate 13 points the other way; neither is a test.

#### L.2 Size of the other-drug part of the instrument (post hoc)

How large is the drug signal inside the instrument, and does it cancel within a plate pair (main paper, Sec. 5.2; App. A.4)? Sec. Ext. 6.1 reads $\nu_{u,-d}$, the median of the other drugs' effects and noise inside $Z_{u,-d}$ (Eq. (S1)), in two ways, both post hoc, on the training rows of the development plates in bridge coordinates (centred within line), with leave-one-plate-out intervals; the same readings on the new plates, computed later, close this subsection. *Level.* For each line, $-\mathbb{E}_l \nu$ is estimated by the mean over the line's units of $W_u - Z_u$, with $Z_u$ the median of all the unit's fit drug rows: the DMSO placebo's reading averaged over the line, in which the plate terms average out because $c_u$ is measured from the line's mean. Over the lines, the median of $\|\mathbb{E}_l \nu\|^2 / \|\operatorname{mean}_r (Y_r - W_u)\|^2$ is 0.666, that of $\|\mathbb{E}_l \nu\|^2 / \operatorname{mean}_r \|Y_r - W_u\|^2$ is 0.034, and the median cosine of $\mathbb{E}_l \nu$ with the line's mean shift is 0.863; the mean of $\|\mathbb{E}_l \nu\|^2$ is 0.094 of $\operatorname{tr} \operatorname{Var}(Z)$. *Variance, from the units.* With $c_u$, $e_u$ and $\nu$ uncorrelated, $\operatorname{tr} \operatorname{Var}(\nu) = \operatorname{tr} \operatorname{Var}(Z) - \operatorname{tr} \left( \operatorname{Cov}(Z, W) \Sigma_c^{-1} \operatorname{Cov}(W, Z) \right)$ (A) or $\operatorname{tr} \operatorname{Var}(Z) - \operatorname{tr}(\hat{\Gamma} \Sigma_c \hat{\Gamma}^\top)$ (B); their shares of $\operatorname{tr} \operatorname{Var}(Z)$ are $-0.033$ [$-0.950$, 0.884] (A) and 0.050 [$-0.206$, 0.306] (B). A variance estimated as a difference can be negative in a sample, and a DMSO-only term would make (A) too large and (B) too small. *Difference, on the pairs.* As in Sec. Ext. 6.1, $\mathbb{E}\|\nu_a - \nu_b\|^2 = \mathbb{E}\|\Delta Z\|^2 - \mathbb{E}\langle \Delta Z, D \rangle$; its ratio to the plate part $\mathbb{E}\langle \Delta Z, D \rangle$ is 0.099 [$-0.945$, 1.144] on all 2250 pairs, 0.035 on the 1667 pairs of plates 6/14 and 0.454 [$-3.724$, 4.633] on the other 583. By plate pair (number of pairs; ratio; the median's ratio-of-sums error; a

**Table S41: Identification diagnostics of the transfer** (training rows; $K = 20$ bridge coordinates; development: $N_{\text{pl}} = 6$ plates, all weight patterns enumerated; new plates $N_{\text{pl}} = 8$ and union $N_{\text{pl}} = 14$: random draws; App. L.1). $p$-values are of $\Gamma = I$ unless stated; sets are 95% scalar sets for $\rho$ in $\Gamma = \rho I$. Unit- and drug-clustered values ignore the shared plate state and are of unknown size. SW: Sanderson–Windmeijer conditional $F$ per component [Sanderson and Windmeijer, 2016], minimum / median over components; CD: Cragg–Donald minimum eigenvalue [Cragg and Donald, 1993]; KP: Kleibergen–Paap rank statistic for rank $K - 1$ (one restriction) [Kleibergen and Paap, 2006], cluster-robust, with a restricted wild-bootstrap $p$ under plate clustering. Placebo: one DMSO well of a unit as the target and the other as the reading (either order); its true transfer is $\Gamma = I$ if the two DMSO wells load the plate state equally, which the equal-loadings row tests (the slope difference of the two DMSO wells on the instrument's target). One scalar per plate set: the set of $\delta$ is computed with $\rho_{\text{dev}}$ held at $\hat{\rho}_{\text{dev}}$; it excludes $\hat{\delta}$ and is not a confidence set. Development $\hat{\rho}_{\text{tr}}$: 0.822 for this table's 2SLS bridge fitted on all development training rows, 0.817 for the frozen bridge (mean of the cross-fitted fold bridges) used by the plate-pair estimators and on the new plates. Instrument checks: App. L.1. One-restriction block (post hoc): each ratio equals 1 under $\Gamma = I$ whether or not $\Gamma$ is scalar; $p$ against 1 from the leave-one-plate-out jackknife over the 6 development or the 8 new plates (union: all 14 plates), and the range of the leave-one-out fits; the new-plate column, the new-plate placebo values and the per-plate signs (sign of each plate's share of $\hat{a} - \hat{b}$, exact two-sided sign test) were computed after the rest of the table; $C_{WW}, C_{YW}, C_{DD}$ as in App. J.3. Computed post hoc after the rest of the table, by the same code and settings after reproducing the stored plate sets exactly (`scripts/r22/plateext_ident.py`): the new-plate DMSO placebo $\hat{\rho}_{\text{2SLS}}$ and its $p$-values; the instrument without salt twins and analogues on the new plates and the union (fingerprints for 296 of 297 and 301 of 302 drug strings; 776 and 1,148 rows change their instrument); the union column of the one-restriction block. –, line × component rows on the new plates and the union: one drug–plate component, so the centrings coincide. –, line × plate set: defined on the union only (within one plate set it is line centring). –, transport: the frozen development bridge is tested on the new plates only. –, lowest-activity tenth: the activity score of the revision protocol was built on the development plates only (it needs that plate set's DMSO noise model). –, $\rho_{\text{iv}}$ and $\rho_{\text{DD}}$: their per-well DMSO and drug–drug moments (App. J.3) were built on the development plates only.

| | Development plates | New plates | Union |
|---|---|---|---|
| *Transfer and test of $\Gamma = I$ (line centring)* | | | |
| $\hat{\rho}_{\text{2SLS}}$ | 0.719 | 0.727 | 0.759 |
| $\hat{\rho}_{\text{tr}} = \operatorname{tr} \hat{\Gamma}/K$ of this design's 2SLS bridge | 0.822 | 0.874 | 0.889 |
| $p$: plate clusters | 0.146 | 0.089 | 0.0058 |
| $p$: unit; drug clusters | $\leq$0.0001; $\leq$0.0001 | $\leq$0.0001; $\leq$0.0001 | $\leq$0.0001; $\leq$0.0001 |
| scalar set, plate clusters | [0.585, 1.540] | [0.710, 1.165] | empty |
| *Other centrings (plate clusters)* | | | |
| line × component: $\hat{\rho}_{\text{2SLS}}$; $\hat{\rho}_{\text{tr}}$; $p$ | 0.710; 0.777; 0.139 | – | – |
| line × component: scalar set | [-2.000, 4.000] (open below, open above) | – | – |
| line × plate set: $\hat{\rho}_{\text{2SLS}}$; $p$; scalar set | – | – | 0.742; 0.0046; empty |
| *One scalar per plate set (union, stacked moments, plate clusters)* | | | |
| $\hat{\rho}_{\text{dev}}$; $\hat{\rho}_{\text{new}}$; $\hat{\delta} = \hat{\rho}_{\text{dev}} - \hat{\rho}_{\text{new}}$ | 0.719; 0.727; $-0.008$ | | |
| $p$ at $\delta = 0$; at $\hat{\delta}$; set of $\delta$ | 0.028; 0.031; [-0.335, -0.065] ($\rho_{\text{dev}}$ held fixed; not a confidence set: it excludes $\hat{\delta}$, and the model is rejected at its own estimates) | | |
| *Transport* | | | |
| $p$ of $\Gamma = \hat{\Gamma}_{\text{dev}}$, the frozen development bridge ($\hat{\rho}_{\text{tr}} = 0.817$), plate clusters | – | 0.116 | – |
| *DMSO placebo ($\Gamma = I$ if the two DMSO wells load the plate state equally)* | | | |
| $\hat{\rho}_{\text{2SLS}}$, either order | 1.127; 0.752 | 0.904; 0.991 | 1.054; 0.886 |
| $p$: plate; unit clusters | 0.333; $\leq$0.0001 | 0.483; 0.0017 | 0.521; $\leq$0.0001 |
| equal loadings: $\hat{a} - \hat{b}$; $p$ plate; $p$ unit | $+0.246$; 0.321; $\leq$0.0001 | $-0.054$; 0.584; 0.119 | $+0.080$; 0.562; 0.0023 |
| per-plate signs of $\hat{a} - \hat{b}$: $+$ / $-$; sign test $p$ (post hoc) | 4 / 2; 0.688 | 4 / 4; 1.000 | 8 / 6; 0.791 |
| *Instrument checks (line centring, plate clusters)* | | | |
| plate-label permutation null: $p$ | 0.375 | 0.169 | 0.017 |
| without salt twins and analogues: $\hat{\rho}_{\text{2SLS}}$; $\hat{\rho}_{\text{tr}}$; $p$; set | 0.719; 0.821; 0.146; [0.585, 1.540] | 0.727; 0.874; 0.089; [0.710, 1.165] | 0.759; 0.889; 0.0058; empty |
| lowest-activity tenth of drugs: $\hat{\rho}_{\text{2SLS}}$; $\hat{\rho}_{\text{tr}}$; $p$; set | 0.922; 0.939; 0.136; [0.445, 1.415] | – | – |
| *One-restriction plate-level readings ($= 1$ under $\Gamma = I$; leave-one-plate-out jackknife; post hoc; size and calibrated p in the text)* | | | |
| $\hat{\rho}_{\text{2SLS}}$; $p$; leave-one-out range | 0.719 [0.568, 0.870]; 0.0049; 0.661 to 0.737 | 0.727 [0.501, 0.953]; 0.025; 0.645 to 0.767 | 0.759 [0.634, 0.885]; 0.0012; 0.721 to 0.787 |
| trace moment $\operatorname{tr}(\tilde{Z}^\top \tilde{Y}) / \operatorname{tr}(\tilde{Z}^\top \tilde{W})$; $p$; range | 0.815 [0.669, 0.962]; 0.023; 0.771 to 0.857 | 0.854 [0.634, 1.073]; 0.159; 0.801 to 0.907 | 0.857 [0.748, 0.967]; 0.014; 0.836 to 0.881 |
| $\rho_{\text{iv}} = \operatorname{tr}(\hat{\Gamma} C_{WW}) / \operatorname{tr} C_{WW}$; $p$ | 0.724 [0.581, 0.868]; 0.0043 | – | – |
| $\rho_{\text{DD}} = \operatorname{tr} C_{DD} / \operatorname{tr} C_{YW}$; $p$ | 0.822 [0.653, 0.992]; 0.043 | – | – |
| $\hat{\rho}_{\text{tr}}$; $p$; range | 0.822 [0.523, 1.120]; 0.185; 0.716 to 0.884 | 0.874 [0.701, 1.047]; 0.129; 0.846 to 0.926 | 0.889 [0.784, 0.994]; 0.039; 0.855 to 0.906 |
| *First stage (line centring)* | | | |
| SW, unit clusters | 93.0 / 247.3 | 59.2 / 87.4 | 140.4 / 284.1 |
| SW, plate clusters | 22.1 / 114.4 | 25.7 / 104.6 | 84.3 / 190.4 |
| CD | 247.2 | 149.6 | 400.4 |
| KP, unit clusters ($\chi^2$ $p$) | 80.3 (p 3.2e-19) | 40.1 (p 2.5e-10) | 123.2 (p 1.3e-28) |
| KP, plate clusters; wild $p$ | 25.9; 0.022 | 19.7; 0.013 | 124.6; 0.0003 |

single plate pair has no plate-level interval): plates 12–3 (79; 0.208; 0.389), plates 13–3 (77; $-0.056$; 0.598), plates 6–14 (1667; 0.035; 0.527), plates 9–13 (389; 2.120; 1.029) and plates 9–3 (38; 6.126; 1.175). Both large values involve plate 9, and the largest rests on the fewest pairs; the other plate pairs whose plates carry different drug sets (libraries) give small values, so a property of plate 9 and a library difference are not separated. *New plates* (post hoc; 50 lines, 400 units, the same definitions and centring). The level is $0.914$ $[0.872, 0.957]$ (leave-one-plate-out interval; development $0.666$ $[0.157, 1.175]$), at a median cosine of $0.990$ $[0.979, 1.002]$ (unclipped, so an upper end can pass 1), and $0.0631$ against $\mathrm{mean}_r \|Y_r - W_u\|^2$: relative to the line's mean shift, the plate's median drug is further from inert at the lower doses of these plates than on the development plates. On the 1,630 pairs the difference has a ratio to the plate part of $0.023$ $[-0.164, 0.211]$ and a share of $\mathbb{E}\|\Delta Z\|^2$ of $0.023$ $[-0.152, 0.198]$ (plate jackknife). No new plate pair carries the same library (the Jaccard index of the two plates' (drug, dose) sets of instrument rows is at most 0.02), although some carry the same drugs at the other dose; so the small difference is not the cancellation by design of the replicate plates. The median's ratio-of-means error $\mathbb{E}\|\Delta Z - D\|^2/\mathbb{E}\|D\|^2$ on these pairs is $0.550$. A level far from zero and a small difference are compatible: the difference cancels whatever the two plates' median drugs share. Recipe (iii) of the main paper (Sec. 6; Sec. Ext. 7) therefore asks for both readings before the plate median is used.

### M The Instrument's Drug Signal: Drug Placement and a Class-Excluded Instrument

This appendix supports the main paper's statement that the instrument is not clean (Sec. 5.2; Fig. 1, path $d \leftarrow p \rightarrow d'$): it asks whether drug placement follows drug strength, whether rebuilding $Z$ without the row's drug class moves the transfer, and whether a predictor leans on the plate.

**Question.** If stronger drugs were placed on particular plates or in particular wells, then information about the plate or the well could predict a drug's effect without knowing the drug. This would bias the pooled moment condition (M2) and could let a model that sees the plate (through its DMSO cells) look better than it is.

**Design.** We measure a drug's strength without Tahoe, by its potency in external cell-line screens (PRISM [Corsello et al., 2020] and GDSC [Yang et al., 2013], matched by compound name, averaged over cell lines; 208 bench drugs matched). Tahoe's development plates come in libraries (a library is a set of drugs plated together at several doses). We test (i) whether external potency differs between libraries, overall and within mechanism-of-action classes, and (ii) whether it depends on the sample order or position of the well (the “first tube”). Null distributions come from permuting drug labels between libraries (i) or within a library (ii); the primary tests (library, sample order, and the permutation test of the unseen-drug diagnostic below) are Holm-corrected [Holm, 1979] as one family. The check is post hoc; its decision rules were fixed before the test was run.

**Result.** (i) Drugs of the first library (plates 1–3) are stronger than the rest by 0.36 standard deviations of potency, 95% interval $[0.15, 0.62]$ (Holm $p = 0.002$). Within mechanism-of-action classes the difference shrinks to 0.21 and is not resolved ($p = 0.12$): the libraries group drugs by class, and the stronger classes sit together. (ii) We detect no “first tube” effect (Holm $p = 0.96$).

**What it means.** Placement is related to drug class, so the instrument's median of the other drugs' effects can carry class information; this is one way in which (M2) can fail, and it is a reason to read the transfer $\hat{\Gamma}$ with caution. It is not evidence that individual strong drugs were put in privileged positions. Our predictors see the plate, at prediction time, only through the unit's DMSO cells (CPA and State also receive the plate as a covariate, Table S28).

**Class-excluded instrument (post hoc).** The placement result above says that the median of the other drugs' effects inside $Z_{u,-d}$ can carry class information, which would break (M2). This check, requested in review, rebuilds $Z_{u,-d}$ for each row from the unit's other drugs whose mechanism-of-action class differs from the class of the row's drug, and re-estimates the transfer with the code and settings of the stored analysis, on the same rows. The classes are the strata of the placement test above (primary), with finer and broader classes as sensitivities. A placebo removes the same number of other drugs at random, so that a change caused only by a median over fewer drugs is not read as a class effect. The reading rules were frozen before the data were read: the class channel is small if the class-excluded $\hat{\rho}_{\mathrm{2SLS}}$ stays within one jackknife standard error of the full one, and class-specific if it lies outside the placebo range. *Result* (Table S42). On the development plates no row is dropped (0.0%). $\hat{\rho}_{\mathrm{2SLS}}$ moves from 0.719 to 0.718, a shift of $-0.02$ jackknife standard errors of the full estimate. It lies just below the placebo range (0.721 [0.719, 0.723]). Removing random drugs moves the estimate up; removing the row's class moves it down, and no placebo draw lies as low, so by the frozen rule the shift is class-specific. In absolute size it is smaller than the placebo's own movement (placebo $p = 0.842$) and far below one standard error. The test of $\Gamma = I$ moves from $p = 0.146$ to 0.148. The first stage is weaker (Cragg–Donald $F$ [Cragg and Donald, 1993]: 247.2 to 207.4), but the placebo weakens it at least as much (200.0), so the weakening comes from fewer drugs, not from class. The trace-type readings ($\hat{\rho}_{\mathrm{tr}}$, the trace moment and the free bridge) move by between $-0.009$ and $-0.014$, also outside the placebo range (placebo $p = 0.0099$ for the trace moment, the smallest value its draws allow): a class-specific component is detectable in every reading, but it is far smaller than the jackknife standard error. Finer classes give a shift of $-0.06$ standard errors (placebo $p = 0.020$), and the broad classes, which drop 1.0% of the rows, $-0.15$ (placebo $p = 0.137$); in every variant the class-excluded $\hat{\rho}_{\mathrm{2SLS}}$ lies below every placebo draw. On L1000 A549 (24 h) the classes come from Connectivity Map (CMap) mechanism annotations [Subramanian et al., 2017]; 68.1% of the rows are annotated and the others leave the design. $\hat{\rho}_{\mathrm{2SLS}}$ is unchanged at the printed precision (0.985 and 0.985, a shift of $-0.03$ standard errors, below every placebo draw, placebo $p = 0.020$). This is a weak test, because few compounds of a row's class sit on its plate. *Reading.* By the frozen rules the class channel is small: no class-excluded estimate moves by as much as one jackknife standard error, although every transfer reading ($\hat{\rho}_{\mathrm{2SLS}}$, $\hat{\rho}_{\mathrm{tr}}$, the trace moment and the free bridge) lies outside its placebo range, so a small class-specific component exists. We find no evidence that (M2) fails through mechanism class by an amount that matters for $\hat{\Gamma}$. The check covers one channel of (M2) only: with 6 development plates only a large class effect would move the transfer by one jackknife standard error, the classes are coarse, and a correlation within a class through similar but unannotated targets cannot be seen. Nor does it test the rest of the plate-map path $d \leftarrow p \rightarrow d' \rightarrow Z_{u,-d}$ (Fig. S1): an association between the row's effect and the other strong drugs that its plate's library holds, whatever their class, stays in $Z$.

**Table S42: Class-excluded instrument** (post hoc; development plates unless marked). Full: the instrument of Eq. (S2); class-excluded: rebuilt from other-class drugs only; placebo: the same number of other drugs removed at random, mean and central 95% range over draws. Class − full: paired jackknife estimate (standard error), leaving out one plate (L1000: one batch); placebo $p$: share of placebo draws whose shift is at least as large in absolute value; the placebo shifts upward, so an estimate below every placebo draw can still have a large $p$. Jackknife standard error of the full $\hat{\rho}_{\mathrm{2SLS}}$: 0.059 (L1000, leave one batch out: 0.013). Shifts quoted in the text are in units of this standard error of the full estimate (the frozen rule); the standard error in the class − full column is that of the paired difference, and an L1000 difference that rounds to zero at the printed precision still lies below every placebo draw. The smallest attainable placebo $p$ is $1/(B+1)$ for $B$ draws: 0.0099 on the development plates (primary classes), 0.020 where fewer draws were made. $F$: Cragg–Donald first-stage statistic. –: no paired jackknife difference or placebo $p$ is computed for a $p$-value or for the first-stage $F$.

| Statistic | full | class-excluded | placebo | class − full | placebo $p$ |
|---|---|---|---|---|---|
| $\hat{\rho}_{\mathrm{2SLS}}$ | 0.719 | 0.718 | 0.721 [0.719, 0.723] | −0.001 (0.003) | 0.842 |
| trace moment | 0.815 | 0.806 | 0.817 [0.814, 0.819] | −0.009 (0.005) | 0.0099 |
| $\hat{\rho}_{\mathrm{tr}} = \mathrm{tr}\,\hat{\Gamma}/K$ | 0.822 | 0.809 | 0.822 [0.817, 0.828] | −0.013 (0.012) | 0.0099 |
| free bridge, mean diagonal | 0.816 | 0.802 | 0.817 [0.812, 0.823] | −0.014 (0.013) | 0.0099 |
| test of $\Gamma = I$, $p$ | 0.146 | 0.148 | 0.149 [0.141, 0.157] | – | – |
| first stage, $F$ | 247.2 | 207.4 | 200.0 | – | – |
| *L1000 A549 (CMap mechanism classes; jackknife over batches)* | | | | | |
| $\hat{\rho}_{\mathrm{2SLS}}$ | 0.985 | 0.985 | 0.985 [0.985, 0.985] | −0.000 (0.000) | 0.020 |
| trace moment | 0.998 | 0.997 | 0.998 [0.998, 0.998] | −0.000 (0.000) | 0.020 |
| $\hat{\rho}_{\mathrm{tr}} = \mathrm{tr}\,\hat{\Gamma}/K$ | 0.954 | 0.952 | 0.954 [0.954, 0.954] | −0.001 (0.001) | 0.020 |
| free bridge, mean diagonal | 0.920 | 0.919 | 0.920 [0.920, 0.921] | −0.002 (0.001) | 0.020 |
| test of $\Gamma = I$, $p$ (batch clusters) | 0.428 | 0.431 | 0.428 [0.426, 0.429] | – | – |
| first stage, $F$ | 88.9 | 89.3 | 88.6 | – | – |

**Does a predictor lean on the plate? (unseen-drug diagnostic; member of the Holm family, post hoc).** A diagnostic of the same script (unseen-drug folds, 285 drugs of the primary set, plate 13 left out) asks how strongly a prediction follows the unit's offset $O_u$: the shrunk mean residual of the unit's seen-drug fit rows against its DMSO reading and the kernel skeleton (the unit offset $o_u$ of App. P), centred within the line. Regressed on $O_u$, the observed responses (measured against the unit's DMSO reading, minus the same kernel skeleton) have slope 1.19 [1.17, 1.21]; with $O_u$ read from the unit's other DMSO well than the one the response is measured against, the slope falls to 0.08, so a share 0.93 [0.92, 0.94] of it is reading noise that the response shares with its own DMSO reference, not plate state. The output of the dynamics model (Sec. Ext. 6.7, annealed noise) beyond its kernel skeleton has slope 0.119 [0.115, 0.123] on $O_u$. The frozen permutation test of this slope, the third member of the Holm family, rejects ($p = 0.017$ after Holm): by the frozen rule, the model's predictions for unseen drugs on seen plates draw on the plate state or on the reading they share with their own DMSO reference, although the slope is small. This is consistent with the unseen-drug result that a drug-free offset of the unit beats the model (Sec. Ext. 6.7).

### N Full Causal Graph and Proximal Identification (Exploratory)

This appendix asks which stand-ins of the hidden plate state would identify the drug effect if the screen's graph also had nodes for well position, the physical well and cell survival, beyond the main paper's Fig. 1. The main paper does not rely on it: because the instrument $Z$ is built from the other drugs' outcomes and is linked to the row's drug through the plate map, it reads $\hat{\Gamma}$ as an estimate of a plate-level bias, and the proximal reading is only approximate (Sec. 3; App. E). For each variant of this fuller graph the appendix asks which proxies still identify the drug effect, and it then checks several edges on data. Everything here is *exploratory* (post hoc in the tiers of Sec. Ext. 5): the graph is our own reading of the Tahoe design [Zhang et al., 2025], the proximal criteria were checked by hand, and the empirical checks are post hoc, on the training rows of one bench with all 14 Tahoe plates, and were not pre-registered.

**Notation and target.** We write $A$ for the compound and $D$ for its dose (together the drug at one dose, $d$ of the main text; in this appendix only, $D$ is the dose, not a plate difference, and lower-case $a, d, \ell$ are values of $A, D, L$), $L$ for the cell line, $U_p$ for the plate state ($c_u$), $W$ for the same-plate DMSO mean ($W_u$) and $Z$ for the median of the other drugs on the plate ($Z_{u,-d}$); a row is one line in one well. The target is the plate-free effect $\theta(a, d, \ell) = \int \mathbb{E}[Y \mid do(a, d), \ell, u]\, \mathrm{d}P(u)$, i.e. the effect transported to a new plate. Even the within-plate contrast is not estimated without bias by $Y - W$: the treated well and the DMSO wells each carry their own position and physical-well effects (check (ii) below).

#### N.1 The graph and the assumption behind each edge

Fig. S8 draws the graph, and Table S43 gives the assumption behind each edge, how certain it is and the check of App. N.3 that targets it.

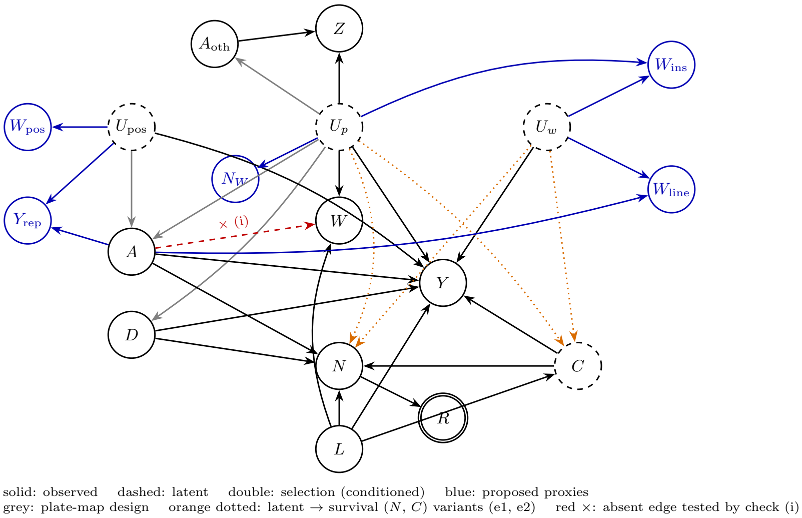


**Figure S8: Full causal graph of a plate-confounded single-cell drug screen (exploratory).** Solid circles are observed, dashed circles latent; the double circle $R$ is the row filter (a selection node, always conditioned on). Grey arrows come from the plate map (design); orange dotted arrows are the “latent → survival” variants (scenarios e1, e2 in Table S44); blue nodes are proposed extra proxies; the red dashed arrow with × is the absent edge $A \to W$ targeted by check (i). Latents: $U_p$ plate (culture batch, media lot, library day; also stands for the plate design), $U_w$ physical well (seeding, pipetting, evaporation; shared by all lines of a well), $U_{\text{pos}}$ well position / first-round barcode well (same index on every plate), $C$ the pre-treatment state of a line in a well. Observed: $N$ survivor count, $R = \mathbf{1}\{N \geq 20\}$, $A_{\text{oth}}$ the plate’s other drugs. Proposed proxies: $W_{\text{pos}}$ (same position, other drugs, other triplets), $Y_{\text{rep}}$ (the replicate plate: same drug, dose, position and line), $W_{\text{line}}$ (other lines in the same well), $W_{\text{ins}}$ (lines in the same well that do not respond to $A$), $N_W$ (the DMSO wells’ survivor count).

#### N.2 Which proxies identify the effect, scenario by scenario

**How the table was made.** Classical identification uses the ID/IDC algorithm [Tian and Pearl, 2002, Shpitser and Pearl, 2006] as implemented in `y0` 0.2.11 [Hoyt et al., 2025] (`identify_outcomes`), cross-checked with `OneLineID` of Ananke 0.5.0 [Lee et al., 2023], on the latent-projected graph. For proximal identification we use the single-step proxy conditions of the proximal ID algorithm [Shpitser et al., 2023, Assumptions 2.1–2.3]; see also Miao et al. [2018] and Tchetgen Tchetgen et al. [2024]. We check them by d-separation on the graph with the latents explicit, with $X = \{L\}$ and, when $R$ is in the graph, always conditioning on $R = 1$: (G0) selection ignorable given the latents, $Y \perp\!\!\!\perp R \mid A, D, U, L$; (G1) latent exchangeability, $\{A, D\} \perp\!\!\!\perp Y \mid U, L, R$ in the graph without the out-edges of $A, D$; (G2) NCE exclusion, $Z \perp\!\!\!\perp Y \mid A, D, U, L, R$; (G3) NCO exclusion, $W \perp\!\!\!\perp \{A, D, Z\} \mid U, L, R$; (G4) relevance, a necessary part of completeness: every component of $U$ has at least one NCO child and one NCE child. (G1) is condition (P0) of Part I (Sec. Ext. 3.1), (G3) and (G2) are its (P1) and (P2), and (G4) is the graph part of (P3) (App. Table S34); the main paper states only the moment conditions (M1)–(M3) and the noise condition (A). The smallest latent set $U$ that passes is found by searching subsets in order of increasing size. With the plate observed (design edges Plate $\to \{A, D, A_{\text{oth}}\}$, Plate $\to U_p$, likewise for the position), `y0` returns the adjustment formula $\sum_{L,\text{Plate}} P(Y \mid A, D, L, \text{Plate})P(L)P(\text{Plate})$ (summed also over the position when $U_{\text{pos}}$ is present); when $R$ is present we additionally check the simplest selection-backdoor condition $Y \perp\!\!\!\perp R \mid A, D, \text{Plate}, \text{Pos}, L$ [Bareinboim et al., 2014, Bareinboim and Tian, 2015] by hand.

**Table S43: Edges and their assumptions** (exploratory). Certainty: *design* = fixed by the plate map; *strong* = biologically or technically near certain; *assumed* = plausible, not tested; *variant* = present only in some scenarios. “Check” points to the empirical checks of App. N.3; —: no empirical check (edges rated strong are taken as given; the density-feedback edge is not drawn).

| Edge | Certainty | Reason | Check |
|---|---|---|---|
| $U_p \to Y, W, Z$ | strong | cells on one plate share one batch; this is why $W$ and $Z$ are proxies | — |
| $U_p \to A, D, A_{\mathrm{oth}}$ | design | the plate map fixes the drugs on a plate; each dose of a drug sits on its own plate | (P) |
| $U_{\mathrm{pos}} \to Y$ | assumed | first-round barcode-well signature | (ii-c): present |
| $U_{\mathrm{pos}} \to A$ | design | triplet plates put the three doses of a drug at the same position | (P) |
| $U_{\mathrm{pos}} \to Y_{\mathrm{rep}}$ | design | plate 14 copies plate 6 well for well | 1,706/1,706 units at the same well |
| $U_w \to Y, W_{\mathrm{line}}, W_{\mathrm{ins}}$ | assumed | seeding and pipetting act on the whole well | (ii-a), (ii-b): present, small |
| $U_w \perp\!\!\!\perp A$ | assumed | physical well events are not assigned with the drug | not tested |
| no $A \to W$ (NCO exclusion) | assumed | DMSO wells receive no drug; possible breach: ambient RNA or barcode collisions | (i): not consistent, low power |
| no $Z \to Y$, no $A_{\mathrm{oth}} \to Y$ | assumed | wells are physically separate; possible breach as above | not tested |
| $A, D, L \to N$ | strong | drugs kill cells, more at higher dose, differently by line | — |
| $C \to N, C \to Y$ | assumed | pre-treatment state (cycle, stress) sets both survival and the survivors’ expression | not testable ($C$ latent) |
| $N \to R$ | design | the bench keeps rows with $\geq 20$ cells | (iii-e) |
| $U_p \to N$ (variant e1) | variant | plate viability | (iii-a), (iii-c): present |
| $U_w \to N$ (variant e2) | variant | failed seeding of a well | (iii-g), (iii-g$'$): present, strong |
| $N \to Y$ (density feedback) | not drawn | survivor density might change expression through contact inhibition (speculative); $N$ would then be a mediator | — |

**Table S44: Identification in 11 graph variants** (exploratory; d-separation checks by hand). “Plate observed”: the adjustment formula is valid on the graph, but $^{*}$positivity does not hold for 89.2% of (drug, dose) cells (App. N.3, (P)), and $^{\dagger}$drug and position are aliased. Proximal columns: “no” names the conditions that do not hold. Last column: the smallest latent set $U$, then NCO / NCE proxies used with the added proxies.

| | Graph | Classical (y0 / Ananke) | Plate observed | Proximal, current $(W, Z)$ | Proximal, added proxies | $U$; NCO / NCE |
|---|---|---|---|---|---|---|
| a | plate latent only | no / no | yes$^{*}$ | yes | yes | $U_p$; $W$ / $Z$ |
| $\mathrm{b}_w$ | a + physical well $U_w$ | no / no | yes$^{*}$ | yes | yes | $U_p$; $W, W_{\mathrm{ins}}$ / $Z$ |
| $\mathrm{b}_{\mathrm{pos}}$ | a + position $U_{\mathrm{pos}}$ | no / no | yes$^{*\dagger}$ | no (G1) | yes | $U_p, U_{\mathrm{pos}}$; $W, W_{\mathrm{pos}}$ / $Z, Y_{\mathrm{rep}}$ |
| b | a $+ U_w + U_{\mathrm{pos}}$ | no / no | yes$^{*\dagger}$ | no (G1) | yes | $U_p, U_{\mathrm{pos}}$; $W, W_{\mathrm{ins}}, W_{\mathrm{pos}}$ / $Z, Y_{\mathrm{rep}}$ |
| $\mathrm{c}_{\mathrm{noR}}$ | a + survival $(C, N)$, no row filter | no / no | yes$^{*}$ | yes | yes | $U_p$; $W, N_W$ / $Z$ |
| c | a + survival + filter $R$ | no / no | no | no (G0) | no | $U_p, C$; $C$ has no proxy |
| $\mathrm{d}_{\mathrm{noR}}$ | b + survival, no filter | no / no | yes$^{*\dagger}$ | no (G1) | yes | $U_p, U_{\mathrm{pos}}$; $W, W_{\mathrm{ins}}, W_{\mathrm{pos}}, N_W$ / $Z, Y_{\mathrm{rep}}$ |
| d | b + survival + filter | no / no | no | no (G0, G1) | no | $U_p, U_w, U_{\mathrm{pos}}, C$; $C$ has no proxy |
| e1 | c $+ U_p \to (N, C)$ | no / no | no | no (G0) | no | $U_p, C$; $C$ has no proxy |
| e2 | d $+ U_p, U_w \to (N, C)$ | no / no | no | no (G0, G1) | no | $U_p, U_w, U_{\mathrm{pos}}, C$; $C$ has no proxy |
| $\mathrm{e2}_{\mathrm{noCY}}$ | e2 without $C \to Y$ | no / no | no | no (G0, G1) | yes | $U_p, U_{\mathrm{pos}}, U_w$; $W, W_{\mathrm{ins}}, W_{\mathrm{pos}}, N_W$ / $Z, Y_{\mathrm{rep}}, W_{\mathrm{line}}$ |

**Reading Table S44.** (1) Classical identification returns “not identified” in every variant, always because of a hidden common cause of drug and outcome: the design ties drug assignment to the plate and the position. With the plate treated as observed, adjustment is valid on the graphs without the row filter but cannot be estimated, because most drug–dose cells sit on one plate. (2) The current proxies $(W, Z)$ pass only in a, $\mathrm{b}_w$ and $\mathrm{c}_{\mathrm{noR}}$. A pass is a statement within one drug ($A = a$), where the plate-map path $A \leftarrow \mathrm{Plate} \rightarrow A_{\mathrm{oth}} \rightarrow Z$ is blocked; it does not cover the pooled moment (M2) of the main paper, which pools all drugs and can fail when a plate’s library groups drugs by class (Sec. 3; App. M). Once a position effect is present, (G1) breaks: $W$ (fixed DMSO positions) and $Z$ (a plate-wide median) carry no information on the target well’s position. A position-matched NCO $W_{\mathrm{pos}}$ and the replicate-plate NCE $Y_{\mathrm{rep}}$ restore it. (3) The hard row filter $R$ is the most serious problem: as long as $C \rightarrow Y$ is present, no proxy set in this graph recovers the effect, because $C$ has no proxy. Without $C \rightarrow Y$ ($\mathrm{e2}_{\mathrm{noCY}}$), filtering opens $A \rightarrow N \leftarrow U_w \rightarrow Y$, and a proxy pair for $U_w$ is needed ($W_{\mathrm{ins}}$ as NCO, $W_{\mathrm{line}}$ as NCE). (4) The physical well effect alone ($\mathrm{b}_w$) is noise, not confounding; it becomes confounding only when selection opens a path through $N$. Because completeness of the proximal ID algorithm is an open question [Shpitser et al., 2023], a “no” means that this proximal route does not go through, not that the effect is unidentifiable.

**Nonparametric versus semiparametric identification.** The proximal g-formula $\mathbb{E}[Y(a)] = \mathbb{E}[h(W, a)]$ needs the bridge equation $\mathbb{E}[Y - h(W, a) \mid Z, A = a] = 0$, and completeness, to hold within the subpopulation $A = a$. A drug–dose on one plate gives a single plate’s $(W, Z)$ in that subpopulation (once per line), so for 89.2% of drug–doses the nonparametric $h(\cdot, a)$ is not identified. Our estimator uses the separable bridge $h(w, a) = \tau_a + \Gamma w$, the linear form behind (S1), *with one $\Gamma$ shared across drugs*. This semiparametric restriction is what lets each drug borrow information from the others, and it is an identifying assumption, stated as such. It is testable: same-dose drugs on several plates and the plate 6/14 replicate can show whether $\Gamma$ varies by drug; check (iii-f) is a first, low-power look.

#### N.3 Empirical checks

Data: a Tahoe bench with all plates, training rows only (42,371 rows, of them 1,400 DMSO rows; 700 units; 2,000 genes); the sealed rows were not opened. Every number below is read by the build from `empirical_checks.json` of the release run of group `t9_checks` (App. X). Null intervals are central intervals of permutation or sign-flip nulls; a $p$ printed as $<0.001$ is the smallest value the null draws can give.

**(P) Positivity.** Of 906 (drug, dose) cells, 808 (89.2%) are on one plate, 94 on two, 3 on three, and the most replicated, Adagrasib, on 14. Of the drugs on more than one plate, 89.9% sit at the same position on all of their plates, so position and drug are aliased. The plates come in triplets: plates that carry the same drugs, one dose per plate, each drug at the same position on every plate of its triplet. Plates 6 and 14 have the same layout: every B1.1 unit sits at the same well on both plates (1,706/1,706 units), and their DMSO wells are at positions 94/95 on both (release group `b1_pos_match`). Some wells of plate 6 are in the held-out test set, which leaves 44 drugs (1,760 row pairs) for replicate comparisons.

**(i) No $A \rightarrow W$: does the DMSO reading move with the plate’s drugs?** Statistic: the pooled cosine between the line-centred same-plate DMSO mean and the plate’s drug signature (signatures from other plates); null from $20{,}000$ plate permutations. Primary, with signatures only from plates outside the triplet (to avoid shared batch effects): cosine $0.151$, null $[-0.176, 0.177]$, two-sided $p = 0.10$. Secondary, signatures from any other plate: cosine $-0.041$, $p = 0.70$. There is no consistent sign that DMSO wells pick up the co-plated drugs, but with 14 plates the test has little power (null half-width about 0.18; on plates 4–6, 10–12 and 14 the primary analysis has only 1.6–4 drugs with a signature per line). The edge stays an assumption.

**(ii) Well effects.** (ii-a) Is the difference between a unit’s two DMSO wells shared across the lines of the well (sign-flip null per plate and line)? The physical-well part (cross-plate mean removed) has ICC 0.041 (null $[-0.001, 0.001]$, $p<0.001$); the fixed-position part (positions 94/95, averaged over plates) has ICC 0.28 (null $[-0.008, 0.024]$, $p<0.001$), so the barcode-well effect is present on DMSO wells too and shared across lines. Variance decomposition (sum over 2,000 genes, median over lines): between plates 16.0, between wells within a plate 8.06. Of the latter, cell-sampling noise is 5.23 (65%; split halves of a median of 300 cells, with recomputed means matching the bench values at correlation 1.000), the fixed position about 1.8 (about 23%, including a small finite-plate bias), and the remaining about 1.0 (about 13%) is the physical well plus line-specific well noise. (ii-b) Treated wells, plate 6 versus plate 14 (1,760 drug–line pairs of 44 drugs over 50 lines; same drug, dose and position, so position and drug effects cancel): after removing each line’s mean, the same-well ICC across lines is 0.084 (null $[-0.001, 0.001]$, $p<0.001$). A drug $\times$ plate interaction shared across lines would add to this and cannot be separated from it. (ii-c) Position effect (plate 13 excluded, other layout; 90 positions): same position, different drug, different triplet, same line: cosine 0.145 [0.120, 0.164] (bootstrap over positions), versus 0.002 at different positions; across lines 0.072 [0.060, 0.082], versus 0.001.

**(iii) Survival and selection.** (iii-a) DMSO wells, $\log N \sim$ line + plate + well: plate $F = 126$, partial $\eta^2 = 0.55$; of the total sum of squares, line 85%, plate 8.4%. (iii-c) Treated wells, $\log N$ relative to DMSO within (drug, dose, line) groups, failed wells removed (63 drugs, 3,640 groups, 7,960 rows): plate fixed effects $F(13, 4307) = 238$, partial $R^2 = 0.42$; without the DMSO normalisation $F = 119$, partial $R^2 = 0.26$. The same drug at the same dose in the same line has systematically different survivor counts on different plates, so $U_p \to N$ is present. (iii-g) Failed wells: 10 of 1,027 treated wells have a median over lines below 20 cells; 7 of them are on plate 1 (0.05 $\mu$M), and the same drug–doses on plate 13 have medians of 1,730–2,434 cells, so these are physical well events, not drug killing. 20% of the rows with $n < 20$ lie in these 10 wells. (iii-g$'$) Plate 6 versus plate 14, count contrast $\log N$ on plate 6 minus $\log N$ on plate 14, with each line’s mean removed: well-level ICC 0.91 (null about $\pm 0.01$). Count differences between replicate plates are almost entirely well-level: $U_w \to N$ is strong. (iii-b) Plate 6 versus plate 14: treated $\log N$ differs by $+0.12$, DMSO $\log N$ by $+0.80$; normalised by DMSO the difference is $-0.68$ $[-0.85, -0.49]$, an over-correction: DMSO counts carry their own wells’ effects, so $N_W$ is a poor viability proxy. The slope of the normalised difference on killing strength is $-0.47$ $[-1.40, 0.30]$ (bootstrap over drugs): no sign that the plate changes a drug’s killing. (iii-f) Replicate residual $\|\Delta\|^2$ regressed on killing strength, controlling for $1/n$: coefficient $-5.4$ $[-16.3, 1.1]$; going from the 10th to the 90th percentile of killing changes the mean residual by $-8\%$. No selection-driven variation of $\Gamma$ by drug is detected, with 44 drugs and low power. (iii-d) Plate viability (DMSO $\log N$) against the first principal component of the DMSO expression plate state (18% of the variance): Spearman $-0.64$ across plates ($n = 14$), $-0.44$ across units. One plate factor moves both survival and expression (descriptive). (iii-e) Size of the row filter: 3.2% of rows have $n < 20$; by dose 3.8% (0.05 $\mu$M), 3.0% (0.5 $\mu$M), 2.6% (5 $\mu$M). The lowest dose has the most filtered rows, so the filter is driven mainly by well events rather than by killing; across drugs, killing strength and the filtered fraction have Spearman 0.33.

**Plate 13.** Its DMSO wells sit at positions 22/23 instead of 94/95, so its $W$ carries a different barcode-well offset; with the position ICC of 0.28 in (ii-a) this offset is not small. Fixed DMSO positions let the line baseline $m_l$ absorb the position offset of $W$ only on the 13 plates whose DMSO wells sit at 94/95, that is, on every plate but plate 13.

#### N.4 Implications for the method

These were proposals for follow-up work. A well-position proxy and precision weights in place of the hard row filter were later tested in the pre-registered different-position test (Addendum B1.10; Sec. Ext. 6.2, Table S3, App. Table S39); the others remain proposals, and none enters the results of the main paper.

- **A position proxy.** Position confounding is the largest gap in the current proxies. Add $W_{\mathrm{pos}}$ (median over wells at the same position, other drugs, other triplets) as an NCO for $U_{\mathrm{pos}}$, and $Y_{\mathrm{rep}}$ (the plate 6/14 twin wells), or the relocated layout of plate 13, as an NCE. The smallest change is a position column (or position fixed effects) in the two-stage bridge (S5), plus a position dimension in $Z$; plate 13’s $W$ needs a 22/23 $\to$ 94/95 offset correction.
- **No hard count filter.** Keeping rows with $n \geq 20$ conditions on a collider [Hernán et al., 2004], the case of scenarios c, d and e. Using all rows with $n \geq 1$ and precision weights ($\propto n$) turns c and d into the variants $\mathrm{c_{noR}}$ and $\mathrm{d_{noR}}$ of Table S44, identifiable with the current proxies ($\mathrm{c_{noR}}$) or with the added ones ($\mathrm{d_{noR}}$); the table has no such variant of e. Failed wells are $U_w$ events: detect them from the other lines of the same well ($W_{\mathrm{line}}$) and drop the whole well, not single rows by $n$. Do not normalise counts by $N_W$ (check (iii-b)); in a dynamic model with a death term, treat $N$ as a

joint outcome rather than conditioning on it. Negative controls can help detect such selection but do not by themselves identify the effect [Arnold et al., 2016].

- **State the semiparametric assumption.** Since 89.2% of drug–doses have no cross-plate overlap, the claim is “identified under a separable bridge with $\Gamma$ shared across drugs”, not nonparametric identification. Test it on the plate 6/14 replicate and on same-dose drugs across plates; check (iii-f) detected no killing-related variation, at low power.
- **Cluster inference by well or by drug.** The physical well effect is shared across the lines of a well (ICC 0.04–0.08 in (ii-a), (ii-b)), so the rows of a well are not independent. Bootstrap intervals must resample at least wells, or drugs (which contain their wells); resampling single (drug, line) rows does not meet this.

**Tools.** None of `y0` 0.2.11, Ananke 0.5.0 or DoWhy implements proximal identification, and none implements identification under selection; we checked this in their source code or documentation. The R package `dosearch` handles selection bias but was not run (no R on our cluster). The proximal criteria above were therefore checked by hand, as d-separation statements on the explicit graph. Whether the proximal ID algorithm is complete is, in the words of Shpitser et al. [2023], “currently open”. Related work on proxy validity concerns restoring effects from proxies [Kuroki and Pearl, 2014], the bias when the proxy exclusions do not hold [Cobzaru et al., 2024], and statistical rather than graphical selection of proxies [Xie et al., 2024].

**Limitations.** (1) The edge $C \to Y$ cannot be tested, because $C$ is latent; whether the count filter can be repaired at all depends on it. (2) The well-level ICC on replicate plates (ii-b) mixes the physical well effect with any drug $\times$ plate interaction shared across lines. (3) The NCO-exclusion check (i) uses few plates and has low power. (4) A “no” in Table S44 means that a proximal route does not go through, not that the effect is unidentifiable. (5) The graph, the scenarios and the checks were set up after the main analyses and on one bench; the counts and correlations above describe this bench only.

### O Replication on a Second Screen

Do the Tahoe plate-pair findings hold on a second screen, and can diagnostics that need no truth pick the correction in advance (main paper, Sec. 5.3, Fig. 3; results in full: App. A.5)? This appendix gives the design, the counts (Table S45) and every registered claim of the A549 replication and of the prospective test on further lines (last paragraphs); Part I summarises both in Sec. Ext. 6.4 and Tables S4 and S5.

**Status and registration.** The replication is a *pre-registered replication* (the tier of Sec. Ext. 5), frozen before its data were read. It was planned after every Tahoe result that it tries to replicate was known. Its addendum `docs/prereg/ADDENDUM_SECOND_SCREEN_20261114.md` fixed the screen, the subset, the estimators, the contrasts, both summaries, the plate-level reading and the decision rule. It was frozen on 2026-11-14 (`07:01:12 CST`) with sha256 `e64d1d582319ce6d8ea1fbdfbab7d0fbfd3255fd5f7f37ef8809c3ae33b68125`, before any expression value of the second screen was read for this audit. The authors asked for the replication on 2026-11-14; under their instruction to run it, the AI agent (GenAI disclosure of the main paper) drafted the addendum, froze it and ran the analysis, so the addendum is agent-drafted. Up to then only metadata had been read (a feasibility job that reads the sample tables) and a synthetic self-test had been run. The hash was written to the run log before the run, and the run script refuses to start if it is absent. The first submission stopped in its synthetic self-test, before any data were read; the resubmission, with the same addendum, is the only run that read L1000 responses. The same on-disk A549 slice had been used earlier in the lab for an unrelated analysis (signatures at both time points); nothing from it enters here, and its outputs were not opened for the addendum.

**Screen and subset.** LINCS L1000 [Subramanian et al., 2017] measures, in bulk wells of arrayed compound plates, a panel of landmark genes; we use its `level3_beta` profiles of the landmark genes. Level-3 profiles have been invariant-set scaled per well and then quantile-normalised across all wells of each plate, treated wells included [Subramanian et al., 2017]. “No correction” here therefore means after a per-plate quantile normalisation, which already removes much of the plate-level shift of the expression distribution. This can bring the transfer toward full and favour subtraction; the replication tests the corrections on the plate difference that the normalisation leaves. CMap's level-4 signatures, robust $z$-scores of each well against the population of the plate's wells or against its vehicle-control wells [Subramanian et al., 2017], are the screen's own versions of both references compared here (the median of the other drug wells and DMSO subtraction). Of the screens on our disk, it alone has a DMSO control on nearly every plate and many plate pairs: 0 of the 224 detection plates of the slice lack a DMSO well at 24 h, and 1 of 74 at 6 h. sci-Plex3 was considered and not chosen, because its compound-dose groups have few plate pairs each. The slice holds a single line, A549 (other lines had to be extracted from the full release, as was later done for the prospective test below), so a unit $u$ is a detection plate and every plate-pair truth compares a compound at one dose on two plates of that line. 24 h is the primary time point (more plates and pairs) and 6 h the registered secondary, analysed by the same pipeline and the same rule.

**Rows, units and response space.** Drug rows are quality-passed wells of a compound at the chosen time point; DMSO rows are quality-passed vehicle wells. A plate enters if it has at least two DMSO wells (so that its noise can be measured from split halves) and at least ten drug wells (for the instrument); otherwise it is dropped with all its rows. The bridge space is spanned by the leading $K = 20$ principal components of the DMSO wells of the kept plates, as many as on Tahoe; unlike on Tahoe, where the basis was fitted on all training rows, it uses DMSO wells only, which keeps treated responses out of the basis. $W_u$ is the mean of the plate's DMSO wells in these coordinates and $w_u$ its deviation from the mean of $W$ over plates (the line-centred reading of App. Table S48, with one line).

**Estimators.** The code and settings are those of the Tahoe analysis, except the basis fitted on DMSO wells only (previous paragraph). Plate pairs are pairs of drug rows of one compound at one dose (rounded to the registered precision) on two plates, with truth $D$ the difference of their profiles; the group label is the (compound, dose) combination. Folds are 5 compound folds; for each fold the bridge, the instrument and the noise are refitted on the other compounds. The instrument $Z_{u,-d}$ is the component-wise median of the plate's fit rows of other compounds. $\hat{\Gamma}$ is the two-stage least-squares bridge of Sec. Ext. 3.1. With bulk wells there is no cell term in the noise: $\Sigma_u = T/J_u$, with $T$ the pooled covariance between the DMSO wells of a plate and $J_u$ its number of DMSO wells, and $\Sigma_c$ is the cross-covariance of random halves of each plate's DMSO wells (20 splits). The corrections are none ($\hat{D} = 0$), DMSO subtraction ($\hat{D} = W_a - W_b$), identify-then-denoise ($\hat{D} = \hat{\Gamma}(\hat{c}_a - \hat{c}_b)$ with $\hat{c}_u = \Sigma_c(\Sigma_c + \Sigma_u)^{-1} w_u$, the Wiener filter of Eq. (S6)) and the median of other drug wells ($\hat{D} = Z_a - Z_b$), whose levels are in Table S46; the secondary corrections listed in the addendum (among them the Wiener filter with $\Gamma = I$ and the cross-fitted scalar $\hat{\kappa}$ times subtraction) enter only as contrasts (*What $\hat{\Gamma}$ adds*, below).

**Summaries, plate level and rule.** Both summaries of Sec. Ext. 5 are computed: the registered mean of per-pair ratios $\overline{\mathrm{rel}}$ over compound-dose groups, and the ratio of summed errors $\mathrm{RoS}$, pooled over all pairs. The plate-level reading (leave-one-plate-out jackknife, Sec. Ext. 5) is the primary reading of every contrast; a compound-dose cluster bootstrap is the headline clustering. The plate-clustered test of $\Gamma = I$ is the test of Sec. Ext. 3.1 (all drug rows, plates as clusters). The reference is the sign of each Tahoe point estimate on both plate sets: under $\overline{\mathrm{rel}}$, identify-then-denoise minus none, identify-then-denoise minus subtraction and the median minus none are negative, and subtraction minus none is positive; under $\mathrm{RoS}$ all of them are negative. A claim *replicates* if the L1000 point estimate has the Tahoe sign and its plate-level 95% interval excludes 0, is *consistent* if only the sign matches (printed as *same sign, unresolved*), and *fails* otherwise. For $\Gamma = I$, the Tahoe reference is the scalar transfer below full of the post hoc one-restriction reading ($\hat{\rho}_{\mathrm{2SLS}} = 0.719$ on the development plates, App. J.3) and the registered test, inconclusive on both Tahoe plate sets ($p = 0.146$ and $0.089$). The claim replicates if $\hat{\rho}_{\mathrm{2SLS}} < 1$ and the test rejects $\Gamma = I$ (its $p$ below the level that matches the 95% intervals), is consistent if only $\hat{\rho}_{\mathrm{2SLS}} < 1$, and fails otherwise. No multiplicity correction is applied to the decisions.

**Table S45: Second screen: counts and diagnostics** (L1000 A549). Pairs: one compound at one dose on two plates. $\hat{\rho}_{\mathrm{tr}} = \mathrm{tr}\,\hat{\Gamma}/K$ of the bridge on all drug rows; reliability $\mathrm{tr}\,\Sigma_c/(\mathrm{tr}\,\Sigma_c + \mathrm{tr}\,\bar{\Sigma}_u)$, with $\bar{\Sigma}_u$ the mean of the plates' $\Sigma_u$; noise ceiling as in Fig. S2 (registered summary). $\Gamma = I$: plate-clustered test, $p$, $\hat{\rho}_{\mathrm{2SLS}}$ and its 95% confidence set. Batches: the clusters of the batch-level readings (post hoc checks below).

| | 24 h (primary) | 6 h (secondary) |
|---|---|---|
| plates (units) | 158 | 66 |
| drug wells | 19,048 | 15,396 |
| DMSO wells per plate (min, median, max) | 2, 19, 38 | 2, 12, 32 |
| pairs | 111,843 | 27,918 |
| compound-dose groups (compounds) | 4,017 (2,395) | 4,203 (2,813) |
| plate pairs | 7,818 | 1,934 |
| processing batches (compound plates); bead batches | 64; 19 | 24; 10 |
| same-batch pairs (plate pairs, groups) | 20,151 (142, 3,947) | 15,576 (73, 4,185) |
| cross-batch pairs (plate pairs, groups) | 91,692 (7,676, 1,455) | 12,342 (1,861, 694) |
| $\hat{\rho}_{\mathrm{tr}}$ | 0.918 | 0.873 |
| reliability implied by $\hat{\Sigma}_c, \hat{\Sigma}_u$ | 0.993 | 0.992 |
| noise ceiling, all pairs | 0.840 | 0.681 |
| $\Gamma = I$: $p$; $\hat{\rho}_{\mathrm{2SLS}}$; set | 0.575; 0.984; [0.920, 1.090] | 0.009; 0.982; empty |

**Table S46: Second screen: relative errors** (headline clustering: compound-dose groups, 95% cluster-bootstrap intervals; 1 = no correction, lower is better). $\overline{\mathrm{rel}}$: mean over groups of the per-pair ratios. *Group-wise RoS*: the ratio of summed errors within each group, averaged over groups; it is not the pooled RoS of the plate-level reading, and with few pairs per group it behaves like $\overline{\mathrm{rel}}$. Same-batch and cross-batch: descriptive split of the registered summary by whether the plates of a pair share a batch (post hoc), with the same cluster-bootstrap intervals.

| | 24 h | | 6 h | |
|---|---|---|---|---|
| Correction | $\overline{\mathrm{rel}}$ | group-wise RoS | $\overline{\mathrm{rel}}$ | group-wise RoS |
| DMSO subtraction | 1.793 [1.589, 2.007] | 1.574 [1.375, 1.780] | 0.676 [0.659, 0.695] | 0.585 [0.568, 0.604] |
| identify-then-denoise | 0.870 [0.837, 0.904] | 0.742 [0.709, 0.776] | 0.620 [0.605, 0.635] | 0.541 [0.526, 0.558] |
| other-drug median ($Z$) | 0.550 [0.535, 0.565] | 0.456 [0.440, 0.472] | 0.485 [0.475, 0.496] | 0.427 [0.417, 0.439] |
| $\overline{\mathrm{rel}}$ *by batch*: same batch; cross batch | | | | |
| DMSO subtraction | 2.122 [1.916, 2.351]; 0.359 [0.312, 0.414] | | 0.721 [0.704, 0.740]; 0.245 [0.227, 0.263] | |
| identify-then-denoise | 1.049 [1.014, 1.087]; 0.243 [0.223, 0.265] | | 0.662 [0.648, 0.678]; 0.213 [0.198, 0.229] | |
| other-drug median ($Z$) | 0.669 [0.653, 0.684]; 0.168 [0.157, 0.181] | | 0.520 [0.509, 0.532]; 0.185 [0.172, 0.199] | |
| noise ceiling | 1.116 [1.090, 1.143]; 0.163 [0.152, 0.176] | | 0.736 [0.718, 0.756]; 0.167 [0.154, 0.180] | |

**Results at 24 h (primary).** The decisions are those of Table S4: 4 of the 9 claims replicate, 5 have the Tahoe sign but are unresolved, and 0 fail. *Corrections against none.* The median of other drug wells beats no correction under both summaries at the plate level ($\overline{\mathrm{rel}}$: $-0.450$ $[-0.547, -0.353]$; RoS: $-0.852$ $[-0.893, -0.812]$). Identify-then-denoise does so under RoS ($-0.830$ $[-0.878, -0.782]$, $p < 10^{-6}$) and has the Tahoe sign but no resolved difference under $\overline{\mathrm{rel}}$ ($-0.130$ $[-0.488, +0.228]$, MDE 0.511). *Subtraction.* Under RoS subtraction minus none is $-0.798$ $[-0.892, -0.705]$, which replicates the sign of the Tahoe ratio-of-sums reading and here is resolved at the plate level; under $\overline{\mathrm{rel}}$ it has the Tahoe sign (subtraction above none, $+0.793$ $[-1.668, +3.255]$) with an MDE of 3.513, far above the difference. On the cross-batch pairs subtraction lies well below no correction under the registered summary (Table S46), so the excess of the registered summary comes from the same-batch pairs. *Identify-then-denoise against subtraction.* Not resolved under either summary (RoS $-0.032$ $[-0.096, +0.032]$; $\overline{\mathrm{rel}}$ $p = 0.401$). *Transfer.* The plate-clustered test does not reject $\Gamma = I$ ($p = 0.575$ over 158 plate clusters), $\hat{\rho}_{\mathrm{2SLS}} = 0.984$ with confidence set [0.920, 1.090], which contains 1; by the rule this is *same sign, unresolved* ($\hat{\rho}_{\mathrm{2SLS}} < 1$); read post hoc, the data are consistent with full transfer. The trace reading of the bridge, $\hat{\rho}_{\mathrm{tr}} = 0.918$, is also near 1. *Reliability.* With a median of 19 DMSO wells per plate, the reliability implied by $\hat{\Sigma}_c$ and $\hat{\Sigma}_u$ is 0.993, against 0.683–0.694 for the two-well reading on the Tahoe development plates, so shrinkage barely changes a reading, and identify-then-denoise is close to subtraction with $\hat{\Gamma}$ applied. *What $\hat{\Gamma}$ adds* (secondary contrasts registered in the addendum, outside its decision rule). Identify-then-denoise minus the

Wiener filter with $\Gamma = I$ is $-0.029$ [$-0.090$, $+0.033$] under RoS ($p = 0.357$), and minus the fitted scalar $\hat{\kappa}$ $-0.029$ [$-0.083$, $+0.025$] ($p = 0.289$): no gain from $\hat{\Gamma}$ is resolved, as under RoS on the Tahoe new plates. *The median against identify-then-denoise* (post hoc). Identify-then-denoise minus the median is $+0.022$ [$+0.008$, $+0.037$] under RoS ($p = 0.003$) and $+0.320$ [$+0.005$, $+0.635$] under $\overline{\mathrm{rel}}$ ($p = 0.047$), uncorrected for multiplicity: the median has the lower error at the plate level. Its reference is the plate's median drug, not DMSO (Sec. Ext. 6.1); $\nu$ on L1000 is in the post hoc checks below.

**Results at 6 h (secondary).** On 66 plates every claim of Table S4 replicates except subtraction minus none under $\overline{\mathrm{rel}}$, which *fails*: subtraction beats no correction under both summaries ($-0.324$ [$-0.539$, $-0.109$] under $\overline{\mathrm{rel}}$). Identify-then-denoise minus subtraction is resolved but small ($-0.056$ [$-0.107$, $-0.005$] under $\overline{\mathrm{rel}}$, $-0.018$ [$-0.029$, $-0.008$] under RoS). $\Gamma = I$ is rejected ($p = 0.009$, $\hat{\rho}_{\mathrm{2SLS}} = 0.982$), but the confidence set is empty: no scalar transfer is consistent with the data, which points, as on the exploratory union of the Tahoe plates (Sec. Ext. 3.1), to a non-scalar transfer or to other-drug effects in $Z$ rather than to a scalar transfer below full; by the rule's wording this counts as *replicates*. The reliability is again near 1 (0.992), and the median of other drug wells again errs less than identify-then-denoise ($+0.026$ [$+0.006$, $+0.045$] under RoS; post hoc).

**Reading.** The post hoc reading of these verdicts, with Prop. S1's scalar condition plugged in, and the qualifiers of every L1000 result are stated once, in Sec. Ext. 6.4. The hypothesis that this reading suggested, that the test of $\Gamma = I$ and the reliability tell which correction a screen needs, was tested prospectively on further lines and is not supported (below).

**Caveats.** (i) *Count mismatch.* The feasibility counts of the addendum state 98,451 pairs on 7,624 plate pairs at 24 h (27,638 on 1,933 at 6 h); the run has 111,843 on 7,818 (27,918 on 1,934), with the plate counts as stated. The addendum's counts were computed with doses rounded to four decimals, before the registered rule (rounding to two significant figures, so that nominally equal doses form one group) was written into it; the rule itself was not changed, and the run log records the mismatch. (ii) *Coverage.* At 24 h the slice keeps only compounds also measured at 6 h, so it holds a median of 59 drug wells per plate (addendum count) of the 313 quality-passed drug wells per plate in the full release; the instrument is the median over the covered wells. At 6 h the coverage is near full. (iii) *Single line.* A unit is a plate, so the replication tests the plate part of the audit but cannot test anything that varies across lines on a plate, such as a line-specific transfer. (iv) *Same batch.* Most compound-dose groups lie only on replicate plates of one batch, whose true differences are small (noise ceiling above 1 on these pairs; Table S46); they dominate the registered summary at 24 h, whose plate-level intervals are wide. This was foreseeable from the feasibility counts: a group-weighted summary over same-batch replicate pairs cannot resolve these contrasts, and a future registration should weight pairs by $\|D\|^2$ or restrict the primary summary to cross-batch pairs. (v) *Tier.* The replication was registered after the Tahoe results were known and covers one assay; by its rule no claim fails at the primary time point, and its post hoc reading (Sec. Ext. 6.4) is not a validation of any correction across screens. (vi) *Preprocessing and batches.* The level-3 input is already quantile-normalised per plate (above), and plates are nested in processing batches, which the leave-one-plate-out jackknife treats as independent; the smallest $p$-values are printed as a bound. A batch-clustered reading is in the next paragraph.

**Post hoc checks (requested by the AI reviews of the GenAI disclosure; summary directory `round7_checks`, Table S82).** *Batches.* At 24 h the 158 plates come from 64 processing batches (compound plates; 24 at 6 h). Leaving one batch out instead of one plate gives, for example, subtraction minus none $-0.798$ [$-0.938$, $-0.658$] and the median minus none $-0.852$ [$-0.937$, $-0.768$] under RoS ($p < 10^{-6}$), identify-then-denoise minus none $-0.830$ [$-0.929$, $-0.731$] (RoS) and $-0.130$ [$-0.437$, $+0.177$] ($\overline{\mathrm{rel}}$, $p = 0.402$); by the registered rule applied to these intervals no verdict changes at either time point. A third unit, the bead batch recorded for each plate (the batch of detection beads; 19 at 24 h and 10 at 6 h, so fewer and larger clusters), leaves the 24 h verdicts unchanged, but at 6 h it turns 8 replicating claims into 5: identify-then-denoise minus subtraction under $\overline{\mathrm{rel}}$ ($-0.056$ [$-0.128$, $+0.015$], $p = 0.108$) and under RoS ($-0.018$ [$-0.045$, $+0.009$], $p = 0.159$) and the test of $\Gamma = I$ ($p = 0.270$) keep the registered direction but are unresolved. The test of $\Gamma = I$ with compound-plate batches as clusters gives $p = 0.599$, set [0.905, 1.110] (24 h), and $p = 0.024$, set empty (6 h). *One restriction.* The one-restriction readings of Sec. Ext. 3.1 at 24 h are $\hat{\rho}_{\mathrm{2SLS}} = 0.984$ $[0.959, 1.009]$ and the trace moment 0.996 [0.980, 1.012] (batch jackknife); both intervals contain $1$; the Tahoe development interval is 0.719 [0.568, 0.870]. $\nu$. Averaged over plates, $\|\mathbb{E}\nu\|^2$ is 0.816 [0.375, 1.257] of the squared mean drug shift, at cosine 0.961 [0.914, 1.007] (unclipped jackknife intervals, so an upper end can pass 1): the median drug is far from inert here too, so the median of the other drug wells changes the reference from DMSO to that drug. Its plate-to-plate difference is 0.015 [0.002, 0.028] of the plate term on all pairs (0.015 [0.001, 0.028] on cross-batch pairs), small against the plate difference. *Noise ceiling.* 0.435 of the same-batch pairs (0.067 of the cross-batch pairs) have $\|D\|^2$ below the noise of the truth, so the per-pair ratio of a perfect correction often exceeds $1$. The same-batch ceiling is 1.116 under the mean of ratios but 0.481 under the ratio of summed errors. A ceiling from the replicate noise of drug wells instead of DMSO wells gives 1.107, so the ceiling above $1$ is an artefact of the mean of ratios, not of a wrong noise estimate. *Same and different wells.* On cross-batch pairs subtraction minus none is $-0.647$ [$-0.759$, $-0.535$] at the same well (8,616 pairs) and $-0.833$ [$-0.903$, $-0.763$] at different wells (83,076 pairs) under RoS (plate jackknife), so L1000 shows no same-well advantage for subtraction.

**Multiplicity of the registered claims (post hoc).** The addendum decides its 9 claims per time point without a multiplicity correction. We applied Holm's step-down adjustment [Holm, 1979] over the 9 claims of each time point (the contrasts under both summaries and the test of $\Gamma = I$) and re-applied the registered rule with the adjusted $p$-values. With the batch-level $p$-values of the paragraph above, no verdict changes: 4 claims replicate before and 4 after the adjustment at 24 h, and 8 and 8 at 6 h. The same holds with the registered plate-level $p$-values (4 and 4; 8 and 8) and with bead batches as clusters (4 and 4; 5 and 5, a 6 h count already below the registered one before any adjustment, as stated above). Treated as one family over both time points (batch level), the replicating claims drop from 12 to 9: at 6 h, identify-then-denoise minus subtraction under $\overline{\mathrm{rel}}$ and under RoS and the test of $\Gamma = I$ (Holm-adjusted $p = 0.142$) keep the registered direction but are no longer resolved. Every primary-time-point verdict is unchanged under each family.

**Prospective test on further lines: status and registration.** The test is *pre-registered prospective* (the tier of Sec. Ext. 5) with respect to the 3 lines it uses; its hypothesis is post hoc relative to Tahoe and to A549, since it was formed after both were scored. The addendum `docs/prereg/ADDENDUM_PROSPECTIVE_20261114.md` fixed the line-selection rule, the diagnostics, the regime rule, the predictions, the primary and secondary readings and the scoring, and was frozen on 2026-11-14 (`08:17:20 CST`) with sha256 `0d5e28cd58f499909cc28abb982ed8012a5238f0f0504f0bc23b8c62da44dba5`. At that time no plate-pair truth of these lines had been built and no error on them computed. What had been read: sample metadata (for the selection), the extracted expression (data staging only) and the frozen diagnostics (file sha256 `69bd0322f0f3a41e1071f95d87c06ebb91c552430bbbfd1bbd2f4d72def33dd9`), computed from the DMSO wells, the instrument and the drug rows, without forming any pair. The agent drafted the addendum and ran the test under the authors' instruction (GenAI disclosure).

**Lines and diagnostics.** A rule fixed in the script before the counts were read keeps, per line, the time point with the most plates among the (line, time) slices with enough plates and compound-dose groups on several plates and not too many pairs (thresholds in the addendum), and takes the lines with the most plates, A549 excluded. Its choice is PC3, U2OS and MCF7 (Table S47). The diagnostics use the settings of the replication (landmark genes, $K = 20$ components of the DMSO wells, the same instrument and test). The frozen regime rule: regime S (subtraction suffices) where $\Gamma = I$ is not rejected and the reading is reliable, predicting no difference between identify-then-denoise and subtraction; regime I (identification needed) where the reading is unreliable, or where $\Gamma = I$ is rejected and $\hat{\rho}_{\mathrm{2SLS}}$ is resolved below $1$, predicting a resolved gain of identify-then-denoise; regime U (undetermined) otherwise, predicting no resolved loss of identify-then-denoise. The predictions against no correction (each correction beats none on every line) and the full statement are in Sec. Ext. 6.4; the reliability thresholds of the rule are in the addendum. The addendum also stated, before any truth, that on U2OS the rule predicts a resolved gain of identify-then-denoise over subtraction while the plug-in of Prop. S1 puts that gain near zero.

**Table S47: Prospective test: lines and frozen diagnostics** (L1000, level-3 profiles; computed before any plate-pair truth). Plates: units with enough DMSO and drug wells; batches: processing batches, the compound plates as in the replication (the primary reading clusters the pairs by batch; no bead-batch reading of this test is stored; a batch of PC3 and a batch of MCF7 carry no pair). $R$: split-well reliability of the DMSO reading (Spearman–Brown). $\nu$/signal: the variance of the other-drug part of the instrument over the plate signal, row level (a moment estimate; a value below 0 reads as small). Hits: the line's registered claims (12 over the 3 lines) that hold under the primary reading.

| | PC3 | U2OS | MCF7 |
|---|---|---|---|
| time point (h) | 24 | 6 | 24 |
| plates; batches | 335; 130 | 330; 70 | 319; 124 |
| pairs (compound and dose on two plates) | 1,097,307 | 306,453 | 1,113,586 |
| reliability $R$ | 0.990 | 0.991 | 0.993 |
| $\Gamma = I$, plate clusters | not rejected ($p = 0.088$), set [0.980, 1.005] | rejected ($p \leq 0.0001$), set empty | rejected ($p = 0.0003$), set empty |
| $\hat{\rho}_{\mathrm{2SLS}}$ | 0.988 | 0.989 | 0.988 |
| $\nu$/signal | 0.086 | $-0.157$ | 0.062 |
| regime | S | I | U |
| hits | 3 | 3 | 4 |

**Results and deviations.** Under the primary reading (ratio of summed errors, leave one batch out) 10 of the 12 claims hold (Table S5). Every contrast against no correction is a hit on every line. The misses are identify-then-denoise minus subtraction on PC3 (regime S: a tie was predicted, the gain is resolved but negligible) and on U2OS (regime I: a resolved gain was predicted, none is seen); on MCF7 (regime U) that claim holds. A line counts as correctly predicted only if all its claims hold, which is true for MCF7 alone. The addendum registered the scalar plug-in as the predictions of regime S on every line; read so, it scores the same tally (10 of 12), with misses on PC3 and MCF7. Its predicted gain of identify-then-denoise over subtraction lies outside every observed interval, although every observed difference is negligible. Of its values against no correction only those of the median on PC3 and MCF7 lie inside the observed intervals; for identify-then-denoise and subtraction it predicts a larger removal than observed on every line. The registered cross-line order of its gain over subtraction (largest on U2OS) is not the observed order (largest on PC3, none on U2OS). *Equivalence reading* (post hoc; counted in no tally). The registered tie of regime S is a point null, an interval containing $0$. Read instead as equivalence within each line's target-free bound on any gain over subtraction (Sec. Ext. 6.4; its formula was written after the truths, its inputs are the frozen diagnostics), the interval of identify-then-denoise minus subtraction is not inside $\pm 0.0064$ on PC3 ($-0.0079$ to $-0.0025$), inside $\pm 0.0085$ on U2OS ($-0.0002$ to $+0.0029$) and inside $\pm 0.0070$ on MCF7 ($-0.0064$ to $-0.0011$). Under this reading the regime-S claim on PC3 would still miss, by the lower end of its interval, and the plug-in would miss on PC3 alone; the U2OS miss of the rule (a resolved gain predicted, none observed) is not a question of margin. *Secondary readings* (not counted): with plates instead of batches as clusters, and without compound-dose groups that hold a large share of a line's pairs, the hits are those of the primary reading; under the registered mean of per-pair ratios the U2OS claim against subtraction also holds. The positive controls Bortezomib and MG-132 hold most of the PC3 and MCF7 pairs, so the ratio of summed errors leans on them. *Deviations.* (i) Before the diagnostics were run, and after a synthetic self-test, the condition “resolved below 1” of regime I was extended so that a leave-one-batch-out jackknife interval of $\hat{\rho}_{\mathrm{2SLS}}$ below 1 also meets it, because a synthetic scalar transfer below $1$ gives an empty scalar set. This extension decided the regime of U2OS: its scalar set is empty, so under the unextended rule it would have been U, and its claim against subtraction (no resolved loss) a hit. (ii) The plug-in score and the per-line truth jobs were added after the diagnostics were read and before any truth. (iii) The full truth path did not fit the job limit on any line (all its jobs timed out). A dated amendment (`docs/prereg/ADDENDUM_PROSPECTIVE_20261114_A1.md`, frozen 2026-11-14 `08:42:18 CST`, sha256 `57ac4d67a5e7b9fd83dfa4f93b1c07358cd467ce449bca1ee034bc3f27900de1`), written before any truth output existed, therefore computes the registered readings with the same jackknife function. It drops only readings that the rule does not use: the compound-dose cluster-bootstrap intervals and the $p$-values of the pigeonhole bootstrap over plates, the dyadic cluster-robust variance (CRVE) and the plate-pair wild cluster bootstrap (App. J). On the stored A549 pairs it reproduces the full path exactly. (iv) A bug in the descriptive point levels of that path stopped the first truth jobs before any output was written; it was fixed and the jobs were rerun. (v) Like the replication, the test uses level-3 profiles of one assay (Sec. Ext. 6.4).

### P Complete Specification: Notation, Model, Losses and Metrics

This appendix defines every symbol, loss and metric of the paper for a reader who has not seen the code. It supports the main paper's Sec. 3, where Eq. (5) estimates the transfer, Sec. 4, which defines the plate-pair error, and Sec. 5.4, which defines the predictor by Eq. (19) and its scores by Eq. (20). It writes the two-stage (instrumental-variable) step from scratch, and gives the predictor, each training loss and each metric with the constants used. The neural numbers of the paper are imported from the original implementation (ledger imports, App. X). The released port was checked against that implementation on its losses, gradients and data build and on a short training run, not by re-running the paper's runs.

**Indices and symbols.** Table S48 lists them. Two conventions hold throughout: a hat marks an estimate ($\hat{\Gamma}$ estimates $\Gamma$), and a tilde marks a quantity centred within its cell line, $\tilde{X}_r = X_r - \mathrm{mean}\{X_{r'} : l(r') = l(r),\ r' \text{ a fit row}\}$, except in $\tilde{x}$, the log-normalised expression (App. W), and in the $\mathrm{gap}_w$ statements (Prop. S2, App. F, App. I), where it marks centring across genes.

**Row sets.** With $\mathrm{tr}(r)$ the event that row $r$ is a training row, $n_{\min} = 10$ and $U_r \sim U(0, 1)$ one fixed-seed draw per row,

$$
\begin{aligned}
\mathcal{B} &= \{r : \mathrm{tr}(r),\ n_r \geq n_{\min}\} \text{ (basis rows; DMSO and hold rows included)},\\
\mathcal{C} &= \{r \in \mathcal{B} :\ d(r) \neq \text{DMSO},\ W_{u(r)} \text{ exists}\} \text{ (candidates)},\\
\mathcal{H} &= \{r \in \mathcal{C} :\ U_r < 0.1,\ n_r \geq 20\}, \qquad \mathcal{F} = \{r \in \mathcal{C} :\ U_r \geq 0.1\} \text{ (hold and fit rows)},
\end{aligned}
\tag{S24}
$$

so a candidate with $U_r < 0.1$ and fewer than twenty cells is in neither set; in the unseen-drug folds the fold's drugs leave $\mathcal{F}$ and $\mathcal{H}$. $\mathcal{F}_u = \{r \in \mathcal{F} : u(r) = u\}$, and $\mathcal{R}_{u,-d} = \{r \in \mathcal{F}_u : d(r) \neq d\}$ (drug labels; salt forms count as different drugs).

**The two-stage step, from scratch.** Stack the fit rows $\mathcal{F}$ in bridge coordinates: $\tilde{S}_r = \widetilde{PY_r - PW_u}$, $\tilde{W}_r = \widetilde{PW_u}$, $\tilde{Z}_r = \widetilde{Z_{u,-d}}$ (tildes: centred within the line). Under Eq. (S1), $\tilde{S}_r = (\Gamma - I)\tilde{W}_r + \text{error}$, but the error contains $-\Gamma e_u$, which is correlated with $\tilde{W}_r = c_u + e_u$; ordinary least squares therefore converges to $\Gamma\Sigma_c(\Sigma_c + \Sigma_u)^{-1} - I$, with $\Gamma$ attenuated toward zero (regression dilution). Two-stage least squares removes the part of $\tilde{W}$ that is noise:

$$
\begin{aligned}
&\text{stage 1:} \quad \hat{W} = \tilde{Z}\big(\tilde{Z}^\top \tilde{Z} + \varrho_1 I\big)^{-1} \tilde{Z}^\top \tilde{W}, \qquad \varrho_1 = 10^{-2}\ \mathrm{tr}(\tilde{Z}^\top \tilde{Z})/K,\\
&\text{stage 2:} \quad \hat{D}^\top = \big(\hat{W}^\top \hat{W} + \varrho_2 I\big)^{-1} \hat{W}^\top \tilde{S}, \qquad \varrho_2 = \lambda\ \mathrm{tr}(\hat{W}^\top \hat{W})/K, \qquad \hat{\Gamma} = I + \hat{D}.
\end{aligned}
$$

Stage 1 keeps the part of the DMSO reading that the instrument predicts. The instrument shares $c_u$ with the reading but not $e_u$, so this part is free of the reading noise. Stage 2 regresses the shift on it. Without ridges ($\varrho_1, \varrho_2 \to 0$) and with as many instruments as components this is $\hat{\Gamma} = I + \tilde{S}^\top \tilde{Z}(\tilde{W}^\top \tilde{Z})^{-1}$, Eq. (S5). The free bridge of Table S35 uses a negligible $\lambda$; the predictors use $\lambda = 1$, which shrinks $\Gamma$ toward $I$. This value was fixed in pre-registration Addendum B, before any compared model was trained, and was not tuned on the scored rows or by cross-validation (an earlier exploratory linear analysis had used 0.1 and 1). No data-driven choice of $\lambda$ enters the predictors' scores. The $\hat{\Gamma}$ inside them is shrunk toward $I$ and is therefore not the unshrunk estimate of Eq. (S5), which the plate corrections of the main paper use (Sec. 3). App. E explains why a proximal reading of these stages, with $W$ and $Z$ as negative controls, is only approximate here.

**Skeleton.** The bridge correction of a row is $V(\hat{\Gamma} - I)PW_u$ in genes. The drug and line effects $(a_d, \beta_l)$ are a two-way additive fit of $Y_r - W_u - V(\hat{\Gamma} - I)PW_u$ on the fit rows by forty sweeps of alternating means, and $\delta_r = a_d + \beta_l + V(\hat{\Gamma} - I)PW_u$. Table S49 (Sec. P.1) states what each variant changes. Most change one part of the model, some only this skeleton step; V6 and V6* change the skeleton, the drift network and its inputs together, and R7 changes both the learning-rate schedule and the number of steps.

**Latent basis.** Each training DMSO cell minus its (well, line) mean is projected off $V$, $x \mapsto (I - VV^\top)x$; $V_\perp$ is the top $N_\perp$ right singular vectors of a random subsample of 20,000 such cells; $Q$ is the QR orthonormalisation of $[V, V_\perp]$ with its first $K$ columns kept equal to $V$. Decoding is exact on the span of $Q$.

**Table S48: Notation.** The indices and main symbols of the paper, with their dimension or type.

| Symbol | Meaning | Dimension / type |
| --- | --- | --- |
| *Indices* | | |
| $p, l, d$ | plate, cell line, drug at one dose (DMSO is the control, not a drug) | labels |
| $u = (l, p)$ | unit: line $l$ on plate $p$; all its wells share one plate state | label |
| $r$; $d(r), l(r), p(r), u(r)$ | row: line $l$ in one drug well (a *DMSO row*: line $l$ in a DMSO well); its drug, line, plate and unit | label |
| $r'$, $\mathcal{R}_{u,-d}$ | another row; the fit rows of unit $u$ whose drug is not $d$ | set of rows |
| $g, k, i, j$ | gene ($g \leq G$), bridge component ($k \leq K$), cell | $G = 2,000$, $K = 20$ |
| $t, t_i$ | model time in $[0, 1]$ (DMSO at 0, read-out at 1); its grid $t_i = i/n_{\mathrm{step}}$ | scalar |
| *Data* | | |
| $x$ | one cell: $\log(1 + 10^4 x^{\mathrm{raw}} / \sum_g x_g^{\mathrm{raw}})$ on the $G$ selected genes; the total $\sum_g$ runs over these genes, not the whole library | $\mathbb{R}^G$ |
| $Y_r, n_r$ | outcome: mean of $x$ over the row's cells; number of those cells | $\mathbb{R}^G$; count |
| $W_u$ | DMSO reading: mean of $x$ over the unit's DMSO wells | $\mathbb{R}^G$ |
| $m_l$ | line mean: mean DMSO profile of line $l$ over all plates (written $B_l$ in App. F and App. C) | $\mathbb{R}^G$ |
| $S_r = Y_r - W_u$ | shift of a row from its own control | $\mathbb{R}^G$ |
| *Plate-level model, Eq.* (S1) *(all in bridge coordinates)* | | |
| $V$ | bridge components: top $K$ right singular vectors of the line-centred training outcomes $Y_r - m_{l(r)}$, $r \in \mathcal{B}$ (the basis rows of Eq. (S24), DMSO rows included); the only definition of $V$ in the paper | $\mathbb{R}^{G \times K}$ |
| $c_u$ | plate state of unit $u$ (latent; what the plate does to line $l$'s cells) | $\mathbb{R}^K$ |
| $\tau_{dl}$ | effect of drug $d$ in line $l$ on a common plate | $\mathbb{R}^K$ |
| $\Gamma$ | transfer: how much of $c_u$ reaches a drug well ($\Gamma = I$: all of it) | $\mathbb{R}^{K \times K}$ |
| $e_u, \varepsilon_r; \nu_{u,-d}$ | noise of the DMSO reading and of the drug well; the other-drug part of the instrument, $\mathrm{med}_{r'}(\tau_{d(r')l} + \varepsilon_{r'})$ (not mean zero before line centring) | $\mathbb{R}^K$ |
| $Z_{u,-d}, \Lambda$ | instrument (Eq. (S2)) and its loading on $c_u$; $\Lambda = \Gamma$ under Eq. (S1) | $\mathbb{R}^K$, $\mathbb{R}^{K \times K}$ |
| $PY_r, PW_u$ | $V^\top(Y_r - m_l)$, $V^\top(W_u - m_l)$: outcome and reading in bridge coordinates | $\mathbb{R}^K$ |
| *Denoising, Eq.* (S6) | | |
| $w_u$ | line-centred reading $w_u = PW_u - \mathrm{mean}_{u' \in l}\, PW_{u'} = c_u + e_u$ | $\mathbb{R}^K$ |
| $\Sigma_c, \Sigma_u$ | covariance of $c_u$ (signal), of $e_u$ (noise) | $\mathbb{R}^{K \times K}$ |
| $R, \hat{R}_{\mathrm{well}}, \hat{g}_u$ | reliability: the matrix $\Sigma_c(\Sigma_c + \Sigma_u)^{-1}$ inside the shrink (estimate $\hat{R}$), and as one number the trace ratio $\mathrm{tr}\,\Sigma_c / \mathrm{tr}(\Sigma_c + \Sigma_u)$ of the main paper's Sec. 3, estimated by $\hat{R}_{\mathrm{well}}$ from the unit's two DMSO wells; denoised plate term $\hat{g}_u = \hat{\Gamma}\hat{R}\,w_u$ | $\mathbb{R}^{K \times K}$ or scalar; $\mathbb{R}^K$ |
| *Predictor, Eq.* (S7) | | |
| $Q = [V, V_\perp]$ | latent basis: the $K$ bridge components and $N_\perp = 30$ components of within-well DMSO variation | $\mathbb{R}^{G \times d_z}$, $d_z = 50$ |
| $z, \zeta_t$ | cell state $Q^\top(x - m_l)$; a simulated cell at time $t$ | $\mathbb{R}^{d_z}$ |
| $\bar{y}_r, w_r$ | $Q^\top(Y_r - m_l)$, $Q^\top(W_{u(r)} - m_l)$ ($d_z$-dimensional, not line-centred; not the $K$-dimensional $w_u$ of Eq. (S6)) | $\mathbb{R}^{d_z}$ |
| $a_d, \beta_l$ | drug and line effects of the two-way skeleton | $\mathbb{R}^G$ |
| $\delta_r, s_r$ | skeleton of row $r$ in genes, and in the latent space $s_r = Q^\top \delta_r$ | $\mathbb{R}^G$, $\mathbb{R}^{d_z}$ |
| $f_\theta, b$ | learned drift network; total drift $b = s_r + f_\theta$ | $\mathbb{R}^{d_z}$ |
| $\sigma, B_t$ | noise scale; Brownian motion | scalar; $\mathbb{R}^{d_z}$ |
| $\rho_0, p_1, \rho_1^\theta$ | the unit's DMSO cells; the row's treated cells; the simulated cells at $t = 1$ | cell sets |
| $\sigma_z$ | per-dimension standard deviation of training DMSO cells (input scaling) | $\mathbb{R}^{d_z}$ |

**Network.** The condition of row $r$ is $\mathrm{cond}_r = [E_d,\ \mathrm{sig}_r,\ \mathbf{1}_l,\ s_r/\mathrm{sd}(s)]$: $E_d$ is the drug embedding: 24 principal components of the 2,048-bit Morgan fingerprint [Rogers and Hahn, 2010] and 8 of the drug-by-target occupancy matrix from ChEMBL 37 [Zdrazil et al., 2024], $O_{dg} = \max_{\text{records of }(d,g)} 5\,\mu\mathrm{M}/\big(5\,\mu\mathrm{M} + 10^{-\mathrm{pChEMBL}}\,\mathrm{M}\big)$ with pChEMBL the record's median pChEMBL value; each column is divided by its standard deviation over drugs. The fingerprint radius is 2, as in every fingerprint call of the code base; the script that wrote the stored fingerprints was not kept; $\mathrm{sig}_r = Q^\top a_d$ divided by its standard deviation over fit rows (V5; zero in V4); $\mathbf{1}_l$ is the line one-hot; standard deviations are over fit rows. A DMSO condition keeps only $\mathbf{1}_l$. The context $\mathrm{ctx}_u$ encodes all training DMSO cells of the unit, $\{z_i/\sigma_z\}$ (at most 100: the extract keeps at most 50 cells per well and line, and a unit has two DMSO wells), by a set transformer [Lee et al., 2019]: a linear map to width 64, two self-attention blocks (4 heads, feed-forward $64 \to 128 \to 64$, SiLU, post-norm), attention pooling with one learned seed and a linear output of width 64. The drift is $b(z,t) = s_r + f_\theta([z/\sigma_z,\ t,\ \mathrm{cond}_r,\ \mathrm{ctx}_u])$, with $f_\theta$ a multilayer perceptron of widths 512, 512 and $d_z$ (SiLU), whose last layer starts at zero so that training starts from the skeleton.

**Simulation and prediction.** Euler–Maruyama with $n_{\mathrm{step}}$ steps and the annealed noise of Eq. (S7):

$$\zeta^{(i+1)} = \zeta^{(i)} + \tfrac{1}{n_{\mathrm{step}}}\, b\big(\zeta^{(i)}, t_i\big) + \sigma\,(1-t_i)\sqrt{1/n_{\mathrm{step}}}\;\xi_i, \qquad \xi_i \sim N(0, I), \quad \sigma = 0.3,$$

started from the unit's DMSO cells. $n_{\mathrm{step}} = 8$ inside the losses, 20 for model selection, 50 at prediction. The prediction simulates four copies of the DMSO cells; with $\bar{\zeta}_1$ their mean, $\mathrm{disp}_r = \bar{\zeta}_1 - w_r$, $\hat{\Delta}_r = \delta_r + Q(\mathrm{disp}_r - s_r)$ and $\hat{Y}_r = W_u + \hat{\Delta}_r$, so the part of the skeleton outside the span of $Q$ is kept.

**Training losses.** A batch draws 16 rows with probability $\propto n_r$; for each, 64 DMSO cells $z_0$ of its unit and 64 of its treated cells $z_1$ are resampled and paired by exact optimal transport (Hungarian assignment on squared distance).

- *Bridge matching.* $\mathcal{L}_{\mathrm{bm}} = \mathrm{mean}\,\big\|s_r + f_\theta(z_t, t) - (z_1 - z_t)/(1-t)\big\|^2$ with $t \sim U[0, 0.98)$ and $z_t = (1-t)z_0 + tz_1 + \sigma\sqrt{t(1-t)}\,\epsilon$ with a fresh $\epsilon \sim N(0, I)$ (a Brownian bridge with constant $\sigma$; only the simulator anneals; as in Sec. Ext. 4).
- *Terminal (weak-form Fokker–Planck) loss.* For the first 8 batch rows the unit's DMSO cells are simulated ($n_{\mathrm{step}} = 8$) and compared with all the row's treated cells: $\mathcal{L}_T = \mathrm{mean}_r\,\big[\mathrm{MMD}^2_{\mathrm{U}}(\rho_1^\theta, p_1) + \mathrm{ED}(\rho_1^\theta, p_1)/d_{\mathrm{med}}\big]$. MMD [Gretton et al., 2012] uses the sum of Gaussian kernels $\exp(-\|x-y\|^2/2h^2)$ with $h \in \{0.5, 1, 2\}\,d_{\mathrm{med}}$ and unbiased within-sample terms (the subscript U marks this unbiased U-statistic estimate); ED is the energy distance below; $d_{\mathrm{med}}$ is the root of the median squared distance among 2,000 random training DMSO cells.
- *DMSO-null loss.* Four units with at least five DMSO cells; their DMSO cells are split at random into halves $A, B$; $A$ is simulated under the DMSO condition with $s = 0$ and $\mathcal{L}_0 = \mathrm{MMD}^2_{\mathrm{U}}(\text{simulated } A, B)$: without a drug the cells must stay put.
- *Far-field loss.* With $\bar{z}$ and $\varrho = (\mathrm{mean}\,\|z - \bar{z}\|^2)^{1/2}$ (not the ridges $\varrho_1, \varrho_2$) the centre and radius of the training DMSO cells, and 64 random unit directions $\omega$, $\mathcal{L}_c = \mathrm{mean}\ \mathrm{ReLU}\big(\langle \omega, b(\bar{z} + 3\varrho\,\omega, t)\rangle\big)^2$: far from the data the drift must point inward.
- *Kernel proximal moment loss.* For $n = 64$ fit rows, residual $\epsilon_r = (\bar{y}_r - \bar{\zeta}_{1,r})/\mathrm{esc}$ with $\mathrm{esc}$ the standard deviation of $\bar{y} - w$ over fit rows; kernel $k_{rr'} = \exp(-\|q_r - q_{r'}\|^2/2h_Z^2)$ on the standardised instrument $q_r = Z_{u,-d}/\mathrm{sd}(Z)$, $h_Z$ the median distance among 2,000 fit rows; $\mathcal{L}_m = \sum_{r \neq r'} k_{rr'}\epsilon_r^\top \epsilon_{r'}/\big(n(n-1)d_z\big)$ [Zhang et al., 2023, Muandet et al., 2020]: the residual must have mean zero given the instrument ($\epsilon_r$ here is this scaled residual, not the drug-well noise $\varepsilon_r$; the kernel form replaces the conditional mean of Eq. (S3), which cannot be computed directly, by its largest covariance with smooth functions of the instrument).
- *Unit-centred residual loss (V5c and the runs S1, S2, S4 only; Addendum C2, where it is called contrastive).* Eight units with fit rows, eight fit rows of each, are simulated ($n_{\mathrm{step}} = 8$); with $\epsilon_r$ the scaled residual of the previous item, $\mathcal{L}_x = \mathrm{mean}\,\big\|\epsilon_r - \mathrm{mean}_{r' \in u(r)}\,\epsilon_{r'}\big\|^2$ over these rows, the error left after the unit's average error is removed (the unit's DMSO noise cancels). It is added with weight 1 (S2: 3) and scaled at initialisation like the other terms. Despite its name it is a squared error, not a contrastive loss.

The objective is Eq. (S25), $\mathcal{L} = \mathcal{L}_{\mathrm{bm}} + \sum_{k\in\{T,0,c,m\}} \kappa_k \mathcal{L}_k$ (V5c adds $\kappa_x \mathcal{L}_x$), with loss weights $\kappa_k = \mathrm{clip}\left(\overline{|\mathcal{L}_{\mathrm{bm}}|}/\overline{|\mathcal{L}_k|}, 1, 100\right)$, the bars averaging ten batches at initialisation (unrelated to the fitted scalar $\hat{\kappa}$ of Sec. Ext. 6.1 and to the OU noise scale $\kappa$ of App. T). Adam, learning rate $10^{-3}$, no weight decay, gradient-norm clip 10, 15,000 steps; every 1,000 steps the latent mean-squared error of $\mathrm{disp}_r$ against $\bar{y}_r - w_r$ on the inner hold rows (two copies, $n_{\mathrm{step}} = 20$) is recorded and the best checkpoint is kept. Fit and hold rows: $\mathcal{F}$ and $\mathcal{H}$ of Eq. (S24). Seed 20261020 for data order and initialisation.

**Metrics.** For a row with prediction $\hat{Y}_r$ (all correlations are across the $G$ genes):

- $r_{\mathrm{line}} = \mathrm{corr}_g(\hat{Y}_r - m_l,\ Y_r - m_l)$; $\mathrm{MSE} = \mathrm{mean}_g(\hat{Y}_r - Y_r)^2$; Pearson-delta $r_w = \mathrm{corr}_g(\hat{Y}_r - W_u,\ Y_r - W_u)$.
- $\mathrm{gap}_w = r_w - \mathrm{mean}_{r'\in\mathcal{O}(r)}\, \mathrm{corr}_g(\hat{Y}_r - W_u,\ Y_{r'} - W_u)$, with $\mathcal{O}(r)$ up to 20 training rows of the same unit and another drug ($n \geq 20$, fixed random order per row; at the test look, training and test rows, Table S14): the part of $r_w$ that is specific to the drug and not shared by every drug of the plate. $\mathrm{gap}$ is the same with $m_l$ in place of $W_u$.
- Aggregation: per-drug mean of the row scores, then the mean over drugs; 95% percentile bootstrap over drugs (2,000 draws, fixed seed); a paired contrast is the bootstrap of per-drug differences and is called higher or lower when its interval excludes zero (a win or worse in the tables of App. T), a tie otherwise.
- Energy distance between cell sets with laws $\pi, \pi'$ in the $d_z$-dimensional latent space, $\mathrm{ED}(\pi, \pi') = 2\,\mathbb{E}\|X - Y\| - \mathbb{E}\|X - X'\| - \mathbb{E}\|Y - Y'\|$ ($X, X' \sim \pi$, $Y, Y' \sim \pi'$, U-statistics): zero only if the clouds coincide, sensitive to shape and not only to the mean [Székely and Rizzo, 2013].
- Unseen drugs (Sec. Ext. 6.7): per row, ED between the observed treated cells and each candidate cloud. *model*: the simulated cells. *shift:*$\langle$*name*$\rangle$: the unit's DMSO cells translated to mean $w_r + Q^\top \hat{\Delta}_r$, with $\hat{\Delta}_r$ the shift predicted by the named mean predictor (krr: the kernel-ridge drug regression; model_mean: the model's own mean). Contrasts (lower is better): P1 = model − shift:krr, split exactly into P1a = shift:model_mean − shift:krr (a better mean) and P1b = model − shift:model_mean (a better cloud at the model's own mean, which can hedge its mean error rather than reflect shape; App. T.3); P2, P3 = model − the model with the drug embedding, or every drug input, permuted across held-out drugs (five derangements). The single-step map is the same network with one deterministic step ($n_{\mathrm{step}} = 1$, $\sigma = 0$) in training, checkpointing and prediction; the static network is a perceptron (two hidden layers of 512, SiLU, last layer zero at the start) on the row condition $\mathrm{cond}_r$ plus the unit's DMSO latent mean and per-dimension standard deviation (not the set encoder's context, and no time input), trained by $n_r$-weighted squared error to the row's latent mean minus the skeleton and stopped at its best hold-row error; it predicts the mean shift directly, its cloud being the translated DMSO cells; the unit offset adds to the krr mean the shrunk mean residual of the unit's fit rows, $o_u = \sum_{r\in\mathcal{F}_u} (Y_r - W_u - \delta_r)/(|\mathcal{F}_u| + 10)$, a mean over the unit's fit rows shrunk toward zero. Rows are averaged over permutations and seeds, then per drug, then bootstrapped as above.
- Plate pairs (Sec. Ext. 6.1): for one drug and line $l$ on plates $a, b$, with rows $r_a, r_b$, the truth is $D = PY_{r_a} - PY_{r_b}$ in bridge coordinates ($\Delta y$ of Prop. S1; the drug cancels). A correction predicts $\hat{D}$ (for identify-then-denoise $\hat{g}_{(l,a)} - \hat{g}_{(l,b)}$), and the relative error is $\|\hat{D} - D\|^2/\|D\|^2$, so that predicting no difference scores 1. Pairs are averaged within clusters (drugs on the development pairs, lines on the new plates) and bootstrapped over clusters; the ratio of summed errors and the plate-level jackknife are defined in Sec. Ext. 5.

#### P.1 Key of names: variants, comparators, plate corrections, scores and protocol codes

The supplement names models, baselines, plate corrections, scores and protocols by short codes taken from the runs. The five tables below define each code in one place: predictor variants and runs (Table S49), comparators and baselines (Table S50), plate corrections (Table S51), scores (Table S52) and protocol codes (Table S53). Plain meanings and the names of the main paper are in App. W.1. A code that appears only in a protocol list and has no result in this paper is marked *not reported*. The evidence tier of each result is stated where the result is printed.

**Table S49: Key 1: predictor variants and runs.** Each row says what the code changes relative to V5, the model of this appendix. In prose, V5 is “our model”, V6 “the separable variant”, V6$^*$ “the registered (shallow) separable variant” and R7 “the longer-trained model”. Unless stated, a run uses V5’s data, losses, optimiser (Adam, constant learning rate $10^{-3}$, $15{,}000$ steps), checkpoint rule and seed 1. “Cosine”: the learning rate decays from its start value to 5% of it over the run. Settings of each run: App. Table S55.

| Code (prose name) | Definition | Used in |
|---|---|---|
| *Our model and its ablations (inner fit rows; development bench)* | | |
| V5 (our model) | The model of this appendix: linear skeleton $s_r$, drift network on $[z, t, \mathrm{cond}_r, \mathrm{ctx}_u]$ with the measured signature $\mathrm{sig}_r$ in $\mathrm{cond}_r$, losses $\mathcal{L}_{\mathrm{bm}}, \mathcal{L}_T, \mathcal{L}_0, \mathcal{L}_c, \mathcal{L}_m$. | Tables S6, S56, S59, S60 |
| V4 | V5 without $\mathrm{sig}_r$ (“no drug signature”). The ablations below are V4 variants. | Tables S6, S63 |
| V4_skel (skeleton only) | The linear skeleton $\delta_r$ fitted on the inner fit rows and scored alone: $f_\theta = 0$, no simulation. It differs from the linear skeleton of Table S6 only in its fit rows. | Table S63 |
| V4_noskel | $s_r = 0$: the network carries the whole drift. | Table S63 |
| V4_mean | Mean pooling of the unit’s DMSO latent cells in place of the set transformer. | Table S63 |
| V4_nobc | V4 without $\mathcal{L}_T$, $\mathcal{L}_0$ and $\mathcal{L}_c$ (bridge matching and $\mathcal{L}_m$ kept). | Table S63 |
| V4_nokmom | V4 without the kernel moment loss $\mathcal{L}_m$. | Table S63 |
| V0–V3 | Superseded iVAE variants of the first pipeline: V0 starts from the pooled line DMSO cells, V1 from the same-plate DMSO cells, V2 adds a bridge moment, V3 the far-field and DMSO force-balance losses. Trained on training rows with $\geq 20$ cells and a DMSO source; their checkpoint was chosen by the MSE on validation rows. | Table S62 |
| V5c | V5 plus the unit-centred residual loss $\mathcal{L}_x$ (training losses above), weight 1; inner split only (Addendum C2). | Table S56 |
| V5k, inner split | V5 on a skeleton read from a file (Addendum B2): the full Kronecker prediction (Table S50), that is the Kronecker posterior mean cross-fitted over five folds of (drug, line) cells plus the ridge-bridge plate term $V(\hat{\Gamma} - I)PW_u$ ($\lambda = 1$). | Table S56 |
| V5k, unseen drugs (P.1; the dynamics model, P-TH-OOD) | Per fold, the skeleton $\hat{a}_d + \beta_l + c_\phi(u)V^\top$: kernel ridge on drug views ($\hat{a}_d$) for held drugs, refitted two-way effects for seen drugs, and the fold’s neural-bridge (NPS) plate term; a seen drug’s signature is its out-of-fold $\hat{a}_d$, so training sees the same kind of signature as the held drugs. Two sets of runs carry the name: the stored seed-1 runs of the earlier code base (P.1, P.3 scoring) and the release-port retrains of Fig. S3 and the seed study. | Fig. S3; App. S.2, R |
| V5k_kron (P.2) | V5 per unseen-drug fold on the P.2 skeleton: the Kronecker posterior (Table S50) plus the fold’s NPS plate term. | App. S.2 |
| V5_krr_uo | V5k (P.1) trained and evaluated with the drug-free unit offset $o_u$ (Metrics above) added to its skeleton. Not the comparator “krr + offset of the unit” (Table S50). | Fig. S3; Table S58 |
| Quality-weighted V5 | V5 with each unit’s rows weighted by the noise of the unit’s DMSO reading (weight in App. R); inner split only; post hoc. | App. R |
| V5-ext | V5 on the published benchmarks W1–W3: unit = context or line, whose control cells replace the plate’s DMSO cells; no plate correction and no $\mathcal{L}_m$; drug embedding $E_d$ set to zero; skeleton cross-fitted over training contexts (W1), the in-sample two-way fit (W2) or the cross-fitted Kronecker prediction (W3); one control unit per step on W3. | Tables S66–S68, S64 |
| *Separable variants (Addendum P; inner split and test look)* | | |
| V6 (separable variant) | Drift $s_r + f_0(z, t, \mathrm{ctx}_u) + f_1(z, t, c_{\mathrm{drug}})$: $f_0$ an MLP of widths 256, 256 that sees the unit’s DMSO set but not the drug; $f_1$ a stack of adaLN residual blocks with a sinusoidal time embedding, conditioned on $c_{\mathrm{drug}} = [E_d,\ \mathrm{sig}_r,\ \mathbf{1}_l]$, with no unit input and no $s_r$ column; with the drug off only $f_0$ acts ($\mathcal{L}_0$). As run, 6 blocks of width 256 (512 registered; deviation P.d3). Its skeleton is the NPS skeleton (Table S50), not the linear one, so V6 changes the skeleton, the drift network and its inputs together (App. H.2). | Table S59; App. V |
| V6$^*$ (registered shallow separable variant; code V6_shallow) | V6 with $f_1$ reduced to 2 blocks of width 256, on the NPS skeleton (at the test look, the test-mode NPS skeleton); chosen among V6, V6_lin, V6_nosep and V6_shallow by the registered rule on the inner hold-out before the test look. | Tables S59, S15 |
| V6_lin | V6 on the linear skeleton. | App. V |
| V6_nosep | V6 whose $f_1$ also receives $\mathrm{ctx}_u$ and the skeleton column $s_r/\mathrm{sd}(s)$, so the plate is no longer kept out of the drug part. | App. V |
| V6 (P.1), V6_kron (P.2) | V6 trained per unseen-drug fold on the P.1 skeleton (as V5k) or on the P.2 skeleton (as V5k_kron); V6_kron is “the separable variant trained on top of the Kronecker model”. | App. S.2 |

| Code (prose name) | Definition | Used in |
|---|---|---|
| *Optimiser and training-length runs (Addenda P.3, P.5, P.6, P.8; exploratory; inner split)* | | |
| R1 | V6* with AdamW, $10^{-3}$ cosine, weight decay 0.05, dropout 0.1 in each $f_1$ block. | App. V |
| R2 | R1’s optimiser for V6. | App. V |
| R3 | V6* with Adam, $3 \times 10^{-4}$ cosine, no regularisation. | App. V |
| R4 | V5 with the cosine schedule from $10^{-3}$, 15,000 steps. | App. V, V |
| R5 | V6 at $3 \times 10^{-4}$ cosine (“Separable, P.3 learning-rate run R5” of Table S59). | Table S59; App. V |
| R6 | V5 at $3 \times 10^{-4}$ cosine (a fairness control for R5). | App. V |
| R7 (longer-trained model) | R4 for 25,000 steps: V5 with the cosine schedule from $10^{-3}$ and 25,000 instead of 15,000 steps. R7 − V5 therefore changes both the schedule and the length (row “R7 (25k steps, cosine) − Our model (15k steps, constant)” of Table S59); the rows R4 − Our model and R7 − R4 of that table separate the schedule and the length (App. V). Seeds 1–3; their mean predicted shift is the “ensemble” (R7 ensemble); at the validation look the three seeds were trained on the inner fit and hold rows. | Tables S59, S60 |
| R8, R9 | V5 at $2 \times 10^{-3}$ cosine; V6 at $5 \times 10^{-4}$ cosine. | App. V |
| R10 | V6 at $3 \times 10^{-4}$ cosine for 25,000 steps; never scored (its predictions were written after the scorer had run), not reported. | — |
| R12 | R4 for 40,000 steps. (There is no run R11.) | App. V |
| S1–S4 (V5+ runs) | Trained as R7 (cosine, 25,000 steps), seed 1 (Addendum P.6): S1 = V5c with $\mathcal{L}_x$ weight 1; S2 = the same with weight 3; S3 = R7 with each drug’s signature replaced by its matrix-Wiener-denoised version (from the fit rows); S4 = S1 with the denoised signature. “V5+” means V5 with one of these additions. | App. V |
| D0, D1 (P.8) | The skeleton’s plate term built from the free bridge applied to the Wiener-denoised reading instead of the ridge bridge on the raw reading: D0 the skeleton alone, D1 the full model on it, otherwise as R7. | App. V |
| Cross-attention variant (P.7) | Registered, never run; not reported. | — |
| *Unseen drugs: maps without dynamics and reference processes (exploratory, post hoc)* | | |
| Single-step map | The dynamics model with one deterministic step ($n_{\mathrm{step}} = 1, \sigma = 0$) in training, checkpointing and prediction. | Fig. S3; Table S70 |
| Static mean network | A perceptron that predicts the row’s mean shift without dynamics: inputs, target and stopping as in the Metrics item above; its cloud is the unit’s DMSO cells translated to that mean. | Fig. S3; Table S70 |
| OU reference ($\kappa^2$; out of fold) | The dynamics model with the Brownian reference replaced by an Ornstein–Uhlenbeck process (Eq. (S26): rate $\theta = \kappa^2/2$, stationary law $N(\mu_u, C_0)$, constant noise), trained on its closed-form bridge; $\kappa^2$ on a grid, or chosen out of fold (each fold takes the $\kappa^2$ with the lowest energy distance on the other folds). | Tables S70, S71 |
| nd, lv, lvk, nl (learned noise; MIX-Seq and Tahoe) | nd: the OU noise times a learned, bounded factor $e^{h_\phi} \in [\frac{1}{3}, 3]$, not linked to the drift (Eq. (S27)); lv: a Langevin reference with a fitted potential $\Phi$ and a learned diagonal mobility $D$, so more noise comes with a stronger pull back (Eq. (S28)); lvk: lv with a learned time scale $d_g$; nl: lv’s learned noise with the OU drift (no link). Comparators: the network drift family (mlp_shared) and the push family (zero drug-off drift). On the Tahoe unseen-drug folds: nd on $\sigma(1 - t)$ or on OU, and lv and nl at the $\kappa^2$ of their OU comparator. | Tables S72, S73 |
| sf-F1, sf-G1, sf-G2, sf-G1b; sf-F2, sf-G0b, sf-G2b (sci-fate arms) | Forms of the noise term $G$ of the sci-fate transition model: sf-F1 a constant; sf-G1 a function of the drug state; sf-G2 of the cell state and the drug (a small network); sf-G1b, sf-G2b sf-G1, sf-G2 with a random effect $b_p$ of the PCR well both in the drift network and in $G$; sf-F2 sf-F1 with $b_p$ in the drift only; sf-G0b sf-F2 with $b_p$ also in $\log G$ (App. T.2). The prefix sf- keeps them apart from the new-plate decisions F1–F4 and the fusion decisions G1, G2 (Table S53). | Table S74 |
| *Time-course protocols of the predictor* | | |
| P-MX; P-MX LOLO | A predictor-SDE family (not the main model: drift families `mlp_shared` and `push`, OU or learned noise) on the MIX-Seq trametinib time course with one held-out time (12 h or 48 h); LOLO: lines held out instead of a time (App. C). | Table S72 |
| P-TH, P-TH-OOD | The predictor on Tahoe; P-TH-OOD: on the unseen-drug folds (the dynamics model). | Fig. S3 |
| MX-D, MX-B, MX-G, MX-X | Earlier MIX-Seq analyses: MX-D time-course dynamics (one-step transfer models and measurement diagnostics); MX-B a cell-level bridge with a time operator; MX-G whether the noise $g$ is identified; MX-X cross-drug transfer. Repository only, not reported. | Table S22 |

**Table S50: Key 2: comparators and baselines.** Mean predictors, the Kronecker model in its forms, the published models and the baselines of the published benchmarks. $S_r = Y_r - W_u$ is a row's shift; $J$ is the all-ones matrix; a view kernel is made positive semi-definite and gets a unit diagonal for covered drugs.

| Code (prose name) | Definition | Used in |
| --- | --- | --- |
| *Tahoe: development bench, inner split and sealed looks* | | |
| Plate DMSO only | $\hat{Y}_r = W_u$: no drug effect. | Table S62 |
| Drug mean (Tahoe) | $W_u$ plus the drug's own mean shift over its fit rows in the other lines; the reference of the registered test contrast. | Tables S6, S56, S59, S60 |
| Drug mean (unseen-drug folds; code mean_drug) | A held drug has no fit rows, so here the drug mean is the zero-drug skeleton plus the unweighted mean of the seen drugs' effects $a_d$: the same predicted effect for every held drug, constant within a unit, so its $\mathrm{gap}_w(\hat{\delta})$ is undefined. A different object from the Tahoe drug mean. | Table S58; App. S.2 |
| Two-way additive | $W_u + a_d + \beta_l$, drug and line effects of $S_r$ by alternating means. | Table S6 |
| Line-embedding ridge | Per-drug ridge regression of the shift on the line's DMSO principal components, $\lambda$ on a random tenth of the fit rows (after Ahlmann-Eltze et al.). | Table S62 |
| Linear skeleton (linear proximal bridge; “plate-level bridge” in App. A) | $W_u + \delta_r$ with $\delta_r$ of the Skeleton paragraph: two-way effects plus the ridge-bridge plate term $V(\hat{\Gamma} - I)PW_u$ ($\lambda = 1$), scored alone. | Tables S6, S59, S15 |
| NPS skeleton (neural-bridge skeleton) | The linear skeleton with its plate term replaced by the neural bridge's $c_\phi(u)V^\top$ (Table S51) and $(a_d, \beta_l)$ refitted by two-way means on $Y_r - W_u - c_\phi(u)V^\top$; scored alone at the test look, and the skeleton of V6 and V6$^*$. | Table S15; App. V |
| Zero-drug skeleton (unseen drugs) | The fold's skeleton with the held drug's effect set to zero: $\beta_l + c_\phi(u)V^\top$ (line effect plus the fold's NPS plate term). | App. S.2 |
| Kronecker model (proximal Kronecker model) | Kernel ridge regression of the plate-corrected shifts $S_r - V(\hat{\Gamma} - I)PW_u$ ($\hat{\Gamma}$ the ridge bridge, $\lambda = 1$), averaged to the (drug, line) grid, with kernel $K_{\mathrm{drug}} \otimes K_{\mathrm{line}}$; $K_{\mathrm{drug}} = J + g_0 I +$ the mean of the view kernels (base views: target occupancy, Morgan-fingerprint Tanimoto, Tahoe MoA), $K_{\mathrm{line}} = J + I + b_1 K_l$ with $K_l$ the cosine of the two-way line effects; missing cells by EM, whose fixed point is the exact posterior mean $F$. Hyper-parameters by $\mathrm{gap}_w$ on a tenth of held-out training pairs of the capped bench (the development bench, at most 50 cells per well and line; Addendum I.2; its $\mathrm{gap}_w$ references included validation rows, App. B.1): $\lambda = 10$ from a grid ending at 10 (an extended grid chose it again), base views, $g_0 = 1$ fixed, $b_1 = 1$ from $\{0, 1\}$. | Tables S6, S56 |
| Kronecker, full | $F$ plus the plate term (the ridge bridge on the bench; the fold's NPS plate term on unseen drugs). | Tables S56, S15 |
| Kronecker drug part | $F$ minus its $J_{\mathrm{drug}} \otimes K_{\mathrm{line}}$ component, the line main effect shared by all drugs, and with no plate term: the drug-specific output. | Tables S6, S59, S60 |
| Kronecker posterior (P.2) | Per unseen-drug fold, the Kronecker model fitted on the seen drugs' fit rows with the hyper-parameters above (no re-tuning); a held drug has all its cells masked, so its prediction is the exact posterior mean $K_{\mathrm{drug}}[d, \mathrm{seen}]\, \alpha\, K_{\mathrm{line}}$; plus the fold's NPS plate term. | Sec. Ext. 6.6; App. S.2 |
| kron_gsign (Kronecker skeleton of the shape trap) | The Kronecker model refitted on each unseen-drug fold, its drug kernel adding a signed gene-graph view of the targets (the W3 view occ_gsign) with the weight of the base views; the skeleton of the exploratory shape analyses. | App. T.3 |
| Kernel ridge on drug views (krr) | $\hat{a}_d$: kernel ridge regression of the seen drugs' effects $a_d$ on the base drug kernel $K = J +$ the mean of the occupancy, fingerprint and MoA view kernels, $\lambda \in \{0.01, 0.03, \ldots, 100\}$ by five-fold cross-validation over the seen drugs grouped by base name (squared error of $\hat{a}_d$); krr skeleton = zero-drug skeleton $+ \hat{a}_d$. “Base drug kernel” in Fig. S9 is this $K$. | Fig. S3; App. S.2 |
| Shifted control cloud (shift:krr; shifted regression cloud) | The unit's DMSO cells translated to the krr mean: a cloud without dynamics (Metrics above). | Fig. S3 |
| Occupancy $k$-NN | Zero-drug skeleton plus the mean $a_d$ of the $k = 5$ seen drugs most similar to the held drug on the occupancy view; the mean over all seen drugs when none has a positive similarity. | App. S.2 |
| krr $+$ offset of the unit | The unit's DMSO cells translated to the krr mean plus the drug-free unit offset $o_u$ (Metrics above); no dynamics. Not V5_krr_uo. | Fig. S3 |
| Drug views and line context | Kernel ridge with one drug view at a time, and gain or direction terms from the line's state of the drug's targets (Tables S26, S27). | Fig. S9 |
| Blend (inner split) | $(1 - w)$ R7 (seed 1) $+\ w$ Kronecker drug part, $w \in \{0, 0.1, \ldots, 1\}$ chosen per drug fold (five base-name folds) on the other folds. | Table S59 |
| Ensemble blend (validation look) | $(1 - w)$ R7 ensemble $+\ w$ Kronecker drug part, $w = 0.700$ frozen before the look. | Table S60 |

| Code (prose name) | Definition | Used in |
| --- | --- | --- |
| Component stacking (P.6) | $\hat{s}_u(M) + (1 - w)\hat{\delta}_M + w\hat{\delta}_K$: only the unit-centred parts are mixed. | App. V |
| *Published models (official code)* | | |
| CPA 0.8.8 | Tahoe development bench and validation look (early stopping on validation cells); W1, post hoc. Not registered for the test look. | Tables S6, S60, S66 |
| scGen 2.1.0 | Tahoe development bench and validation look; W1. Not registered for the test look. | Tables S6, S60, S66 |
| State (arc-state 0.11.1) | Tahoe development bench and validation look (checkpoint by validation loss); W2, post hoc. Not registered for the test look. | Tables S6, S60, S67 |
| GEARS | Not run; only its simulation split is re-implemented for W3. | — |
| *Published benchmarks W1–W3 (no plate correction: $W$ is the control mean)* | | |
| No change | Shift 0. | Tables S66–S68 |
| Perturbation mean | W1: the perturbation’s mean shift over the training contexts. W2: the gene’s mean shift over the other lines (the context mean if it is measured nowhere else). W3: the mean shift of all training single-gene perturbations (pairs: of all training pairs), since test genes are unseen. | Tables S66–S68, S64 |
| Context mean (W2) | The mean shift of the held line’s training genes, the same for every test gene of that line ($\mathrm{gap}_w = 0$ by construction). | Table S67 |
| Two-way additive (W2) | Gene effect plus line effect. | Table S67 |
| Linear (W3; after Ahlmann-Eltze et al.) | $b + GWP^\top$ with $G$ the top 10 principal directions of the centred training single-gene shift matrix, $P$ the rows of $G$ of the target genes, $W$ by ridge 0.1 on both sides and $b$ the mean training shift; pairs $f(a) + f(b)$. | Table S68 |
| Additive (W3 pairs) | The sum of the two genes’ observed training single shifts (a gene without one gets the mean single shift). | Table S68 |
| “Proximal Kronecker (ours)” on W1–W3 | No plate correction is involved, so neither proximal nor, on W1 and W3, a Kronecker product. W1: kernel ridge over contexts, $K = J + I + b_1 K_c$ ($K_c$ cosine of the contexts’ centred control means), $\lambda \in \{0.3, 1, 3, 10\}$ and $b_1 \in \{0, 1, 3\}$ by leave-one-training-context-out Pearson-delta. W2: Kronecker ridge over (gene, line), $K_{\mathrm{gene}} = J + g_0 I$, $K_{\mathrm{line}} = J + I + b_1 K_l$, chosen by $\mathrm{gap}_w$ on the inner hold-out; its drug part removes the line main effect. W3: kernel ridge over target genes, $K = J + g_0 I + b_2 K_{\mathrm{GO}} + b_3 K_{\mathrm{resp}}$ (Jaccard of GO sets; cosine of the training response columns), pairs $f(a) + f(b)$ plus a ridge interaction, chosen by $\mathrm{gap}_w$ on GEARS’ validation conditions. | Tables S66–S68, S64 |
| Shuffled controls | W1: the held context’s control mean swapped for a random other context’s in $K_c$; W2: the perturbation mean with gene labels permuted within the held line’s test keys; W3: the GO and response kernels computed after permuting gene labels, and the linear predictions permuted among test keys. Same hyper-parameters as the unshuffled model. | Tables S66–S68 |

**Table S51: Key 3: plate corrections.** Each correction predicts the plate difference $D$ of a pair of units $a, b$ (same drug and line) in the 20 bridge coordinates; $\Delta w = w_a - w_b$ is the difference of their DMSO readings, $\hat{c}_u$ a denoised reading and $\hat{\Gamma}$ the free 2SLS bridge unless stated.

| Code (prose name) | Definition | Used in |
| --- | --- | --- |
| *Corrections of the main paper* | | |
| No correction | $\hat{D} = 0$ (relative error 1). | Fig. S2; Table S35 |
| Subtraction (DMSO subtraction, $\Gamma = I$) | $\hat{D} = \Delta w$. | Tables S35, S3 |
| Identify only (free linear bridge $\hat{\Gamma}$, 2SLS) | $\hat{D} = \hat{\Gamma}\Delta w$, the free 2SLS bridge (negligible second-stage ridge, first-stage ridge $10^{-2}$) on the raw reading. | Table S35; Fig. S2 |
| Identify only, held-out compound (H3$'$; “$\Gamma\, dW$”) | A separate full 2SLS bridge, ridge $10^{-2}$ in both stages, in $k = 10$ components (5 and 20 as sensitivities) of a 50-component basis of the all-plates extract without Adagrasib, applied to $dW$, each plate’s DMSO deviation from the line’s cross-plate mean; “$dW$” is subtraction and “zero” no correction. Not the $K = 20$ free bridge. | App. V |
| Linear bridge, ridge toward $I$ | The same 2SLS with a second-stage ridge $\lambda = 1$ on $\Gamma - I$ (two-stage step above), on the raw reading: the plate term inside the predictors’ skeleton, not the skeleton itself. | Table S35 |
| Denoise only (Wiener filter, $\Gamma = I$) | $\hat{D} = \hat{c}_a - \hat{c}_b$ with the Wiener filter $\hat{c}_u = \hat{\Sigma}_c(\hat{\Sigma}_c + \hat{\Sigma}_u)^{-1} w_u$; “Wiener filter” names this shrink only. | Table S2 |

| Code (prose name) | Definition | Used in |
| --- | --- | --- |
| Identify-then-denoise (IDD; code tw_lin:lin:P) | $\hat{D} = \hat{\Gamma}(\hat{c}_a - \hat{c}_b)$ with the well-level noise model $\hat{\Sigma}_u = f_u \hat{T}_l + \hat{S}_u/n_u$ (Eq. (S12)) and $\hat{\Sigma}_c$ the line-pooled cross-covariance of split halves (the unit's two DMSO wells). Part I also calls it the Wiener estimator; code names tw_lin:⟨bridge⟩:⟨noise⟩ mark the whole family. | Fig. S2; Tables S35, S60 |
| IDD on replicate plates and positions (tw_lin, tw_lin_w) | The same estimator with the two-well DMSO noise model ($\hat{\Sigma}_u$ from the line-pooled outer product of the difference of a unit's two DMSO well means) and, for tw_lin_w, rows weighted $n/(n + n_0)$ with failed wells dropped; basis and fits from the other plates (replicate test) or base-name drug folds (positions). | Table S3; App. J.4 |
| Cell-level vs well-level noise | Cell-level: $\hat{\Sigma}_u = S_u^{\mathrm{tot}}/n_u$, all the unit's DMSO cells exchangeable, $\hat{\Sigma}_c$ from random cell halves. Well-level: as for IDD, from the two wells. | Table S35; App. V |
| Fitted scalar $\hat{\kappa}\times$DMSO | $\hat{\kappa}_f \Delta w$, $\hat{\kappa}_f = \sum \langle \Delta w, \Delta y \rangle / \sum \lVert \Delta w \rVert^2$ over the training-fold pairs: supervised by the pair truths. | Table S35; App. V |
| Target-free scalar $\hat{\rho}_{\mathrm{tr}} \hat{R}_{\mathrm{well}}\times$DMSO | $\hat{\rho}_{\mathrm{tr}} = \operatorname{tr} \hat{\Gamma}/K$ of the fold's free bridge times the trace reliability from the unit's two DMSO wells; $\hat{\rho}\hat{R}\times$DMSO: the same with $\hat{R}$ from 20 random splits of the unit's DMSO cells (Spearman–Brown); $\hat{\rho}_{\mathrm{tr}}\times$Wiener: $\hat{\rho}_{\mathrm{tr}}(\hat{c}_a - \hat{c}_b)$. On the new plates $\hat{\rho}_{\mathrm{tr}}$ is $\operatorname{tr} \hat{\Gamma}/K$ of the mean of the five fold bridges. | Tables S35, S2 |
| Other-drug median | $\hat{D} = Z_a - Z_b$, the medians of each unit's other drug wells (sample-based normalisation; it reads treated wells). | Table S2; App. O |
| Mixed-model plug-in | $\hat{D} = \hat{B}\Delta w$, $\hat{B} = \mathrm{Cov}(Y_r, W_u)\mathrm{Var}(W_u)^{-1}$; “re-estimated on the new plates” refits $\hat{B}$ there. | Table S2 |
| *Further corrections of the development and new-plate pairs (E1 family)* | | |
| Unit fixed effects (from shared drugs; “proxy-free” in older text) | Least squares $Y_r = a_{d(r)} + \lambda_{u(r)} +$error on the fold's fit rows without the pair's drug and without any DMSO well; $\hat{D} = \lambda_a - \lambda_b$, defined only when both units lie in one connected component of the drug–unit graph. It uses the other drugs, not the DMSO proxy. | Table S35 |
| Fusion with fixed effects (E1.g) | Inverse-variance combination $g_1 + V_1(V_1 + V_2)^{-1}(g_2 - g_1)$ of IDD ($g_1$) and fixed effects ($g_2$), with $V_2$ from connecting-drug halves (full-matrix version reported); also a small supervised network. | Table S35; App. V |
| Doubly robust, Riesz (E1.dr) | $\hat{D} = (h_a - h_b) + \mathbb{E}_n[q(Z)(\lambda_u - h_u)]$: IDD $h$ plus the residual of the fixed-effect unit effects $\lambda_u$ against $h$ on linked units, weighted by a Riesz representer $q$ linear in the instrument and fitted without outcomes. | Table S35; App. V |
| Neural bridge (NPS) | The linear plate term is replaced by $c_u = c_\phi$(the unit's DMSO latent cells), a set encoder (mean and standard-deviation pooling of a per-cell MLP, plus the unit's reading, then an MLP head), fitted on the fit rows by the kernel maximum-moment restriction on $Z$ (Gaussian kernel, median bandwidth; residuals centred within line and drug–plate component) with a ridge on $c$; ridge and step count chosen once by unit-held-out cross-fitting. Plate-pair prediction: the difference of $c_u$ between the two units, with no shrink. | Tables S35, S60 |
| $\hat{R}\times$neural bridge | The NPS plate-pair prediction times the fold's split-cell reliability $\hat{R}$; no transfer factor. | Table S35 |
| Neural-bridge prediction rescaled by the Wiener shrink factor | The NPS prediction times the per-pair Wiener factor $\lVert \hat{c}_a - \hat{c}_b \rVert / \lVert w_a - w_b \rVert$: an approximation fixed in Addendum E1.t (NPS has no linear map to apply to $\hat{c}$); no refit. | Table S35 |
| Kernel score (KDE; tw_kde) | Tweedie with a kernel density of the readings: $\hat{c}_u = \sum_{j \neq u} \pi_j w_j$, $\pi_j \propto N(w_u; w_j, \hat{\Sigma}_u)$ over the other units' line-centred readings. Its atoms are noisy readings, so it shrinks less than the Wiener filter; $\hat{\Gamma}$ is applied afterwards. | Table S35 |
| Neural score network (tw_nn) | One noise-conditional MLP (two layers of 128, SiLU, input $[w, \log \operatorname{diag} \Sigma]$) trained by denoising score matching on all units' readings (added noise $\tau\Sigma_j$, $\tau$ log-uniform on $[0.05, 3]$), used in Tweedie's formula; not cross-fitted. | Table S35 |
| Per-component denoisers (E1.n, A–D; $N_{\mathrm{A}}$–$N_{\mathrm{D}}$) | A: a full-dimensional residual network added to the Wiener score; B: one-dimensional score networks; C: a Gaussian-mixture prior (1–3 components by held-out likelihood); D: NPMLE, a Kiefer–Wolfowitz nonparametric prior on a grid fitted by EM. B–D act on each coordinate of the generalised eigenbasis of $(\hat{\Sigma}_c, \operatorname{mean}_u \hat{\Sigma}_u)$, not on each bridge component. Every learned piece is cross-fitted over five unit folds; the result is multiplied by $\hat{\Gamma}$. | Table S35; App. V |
| Per-component Gaussian reference (tw_lin_sep) | The separable Gaussian posterior mean $\hat{c}_k = \lambda_k/(\lambda_k + s_{uk})\, z_k$ in that eigenbasis: IDD without each unit's off-diagonal noise terms there. | Table S35 |
| *Comparators of the replicate-plate and position tests (B1.1, B1.10)* | | |

| Code (prose name) | Definition | Used in |
| --- | --- | --- |
| ComBat | Parametric empirical Bayes (our port, checked against `scanpy`) fitted in the 20 bridge coordinates on the other plates’ rows, plate as batch and drug, dose and line protected; the two test plates enter as new batches whose location shift is estimated from their DMSO rows; $\hat{D}$ is the difference of the two shifts, the same for every line (the scale term does not enter). | Table S3 |
| RUV-III, latent port | Our port of RUV-III in the bridge coordinates: $V_k$ = top right singular vectors of the residuals of replicate groups (drug $\times$ dose $\times$ line; DMSO rows grouped by line) on the other plates, every coordinate a negative control; $k$ from $\{1, 2, 4\}$ by leave-one-plate-out error; $\hat{D} = V_k V_k^\top \Delta w$. | Table S3 |
| RUVs | As RUV-III, with the DMSO rows of each line as the replicate set. | Table S29 |
| DMSO z-normalisation | For the truth $PY_b - PY_a$, $\hat{D} = (W_b - W_a) + (s_b/s_a - 1)(Y_a - W_a)$, with $s_u$ the per-coordinate standard deviation of the unit’s DMSO cells: it assumes $(Y - W_u)/s_u$ is plate-free and reads plate $a$’s treated row. | Table S29 |
| Position proxy ($W_{\mathrm{pos}}$, $Z_{\mathrm{pos}}$) | Precision-weighted means of training rows at the same barcode well position and line, from other plate-group folds and other base drugs, those folds split alternately into $W_{\mathrm{pos}}$ (negative-control outcome) and $Z_{\mathrm{pos}}$ (its instrument); 2SLS of the shift on $[W_u, W_{\mathrm{pos}}]$ with instruments $[Z, Z_{\mathrm{pos}}]$, and the denoised position term added to IDD. $Z_{\mathrm{pos}}$ is not the node $Y_{\mathrm{rep}}$ of App. N. | Table S3; App. J.4 |
| Precision weights $-$ hard filter (D2 of B1.10) | IDD with rows weighted $n/(n + n_0)$ and failed wells dropped, minus IDD on rows with $n \geq 20$ at unit weight. | App. J.4 |
| *Reference lines and summaries* | | |
| Noise ceiling | The mean over pairs of $\sigma_i^2/\lVert D_i\rVert^2$, with $\sigma_i^2 = \operatorname{tr}\hat{S}_a/n_a + \operatorname{tr}\hat{S}_b/n_b$ the cell-sampling variance of the two drug-row means; it leaves out well-to-well noise, so it is a lower bound on the error of a perfect correction. | Fig. S2; Table S3 |
| $\hat{\rho}_{\mathrm{tr}}$, $\hat{\rho}_{\mathrm{2SLS}}$, $\rho_{\mathrm{iv}}$, $\rho_{\mathrm{DD}}$ | One-number summaries of a fitted transfer: $\hat{\rho}_{\mathrm{tr}} = \operatorname{tr}\hat{\Gamma}/K$; the others are defined with the reliability-inflation bound (App. J.3) and the diagnostics of App. L. | App. J.3 |
| L1000 corrections | No correction, subtraction, identify-then-denoise, the other-drug median and the scalar plug-in on the second screen. | App. O |

**Table S52: Key 4: scores.** Correlations are across the genes of one row (Tahoe: $G = 2,000$); a row’s score is averaged over its drug’s rows, then over drugs, unless stated.

| Code | Definition | Used in |
| --- | --- | --- |
| $r_{\mathrm{line}}$ | $\mathrm{corr}_g(\hat{Y}_r - m_l,\, Y_r - m_l)$: the whole prediction against the line’s DMSO mean, plate included. | every predictor table |
| MSE | $\mathrm{mean}_g(\hat{Y}_r - Y_r)^2$. | every predictor table |
| $r_w$ (Pearson-delta; $r_{\mathrm{within}}$) | $\mathrm{corr}_g(\hat{Y}_r - W_u,\, Y_r - W_u)$, against the unit’s DMSO reading $W_u$ (the mean of the unit’s DMSO wells, not one same-well control); it shares the reading’s noise with the target, so it is inflated. On W1–W3 it is “Pearson-delta $r$” with $W$ the control mean. | Tables S62, S66 |
| $\mathrm{gap}_w$; gap | $r_w$ minus the mean correlation of the same predicted shift with the shifts of up to 20 other drugs of the same unit (references $\mathcal{O}(r)$): the drug-specific part. gap: the same with $m_l$ in place of $W_u$. | every predictor table |
| $\mathrm{gap}_w^{\mathrm{spec}} = \mathrm{gap}_w(\hat{\delta})$ | $\mathrm{gap}_w$ of the unit-centred prediction $\hat{p}_r - \hat{s}_u$, with $\hat{s}_u$ the model’s mean prediction over the unit’s scored rows (inner split: $R_u$; unseen drugs: the fold’s evaluation rows of the unit). Undefined for a prediction that is constant within a unit. The two notations name one score. | Tables S56, S60, S58 |
| $\pi_r$ | Drug-specific share $\lVert\tilde{\hat{\delta}}_r\rVert/\lVert\tilde{p}_r\rVert$ of Prop. S2. | App. C.8 |
| top-50 ($r_{\mathrm{top50}}$) | $r_w$ on the row’s 50 genes with the largest observed $\lvert Y_r - W_u\rvert$ (genes chosen from the target, per row). | Tables S62, S67 |
| Discrimination (W2) | For each test key, the rank of its own observed shift among the fold’s test keys by L1 distance to the predicted shift; score $1 - \mathrm{rank}/(N - 1)$ (1: its own shift is nearest; 0.5: chance). | Table S67 |
| Split-half ceiling of $r$ (W1) | $\sqrt{2\rho/(1 + \rho)}$, with $\rho$ the mean correlation between shifts built from random halves of the perturbed and the control cells (Spearman–Brown): the Pearson-delta a perfect prediction reaches under cell-sampling noise. | Table S66 |
| ED; relED | Energy distance between cell clouds in the latent space (Metrics above); relED (MIX-Seq): ED of the simulated to the observed cells divided by that of the line’s DMSO cells, summed over lines. | Fig. S3; Table S72 |
| MMD | Maximum mean discrepancy; a training loss only ($\mathcal{L}_T$, $\mathcal{L}_0$). | — |

| Code | Definition | Used in |
| --- | --- | --- |
| NLL, transition MSE (sci-fate) | Gaussian transition negative log-likelihood per dimension, and the squared error of the transition mean, at the held-out times. | Table S74 |
| Relative error (plate pairs) | $\lVert\hat{D} - D\rVert^2/\lVert D\rVert^2$ for one pair; 1 for predicting no difference. | Fig. S2 |
| rel-bar (registered summary) | The mean over clusters (drugs on the development pairs, lines on the new plates) of each cluster’s mean relative error. | Tables S35, S3 |
| RoS | Ratio of summed errors $\sum_i \lVert\hat{D}_i - D_i\rVert^2/\sum_i \lVert D_i\rVert^2$ (post hoc), also group-wise; plate level: leave-one-plate-out jackknife (App. J.2, K). | Table S2 |
| Cosine; oracle-length floor | The cosine of the angle between $\hat{D}$ and $D$; the best length along a fixed direction leaves $1 - \cos^2$ (Prop. S6). | Fig. S2 |

**Table S53: Key 5: protocol codes.** The addenda of the pre-registration file are listed with their dates in App. U; this key resolves the codes that look alike. P1–P3 (no dot, no parentheses) are contrasts; (P0)–(P4) in parentheses are conditions; P.1–P.8 with a dot are addenda; P-MX and P-TH with a hyphen are predictor protocols.

| Code | Meaning | Where |
| --- | --- | --- |
| P1, P1a, P1b, P2, P3 | Energy-distance contrasts on unseen drugs: P1 = model − shifted control cloud, split into P1a (a better mean) and P1b (a better cloud at the model’s own mean); P2, P3 = model − the model with its drug embedding, or every drug input, permuted across held drugs (Metrics above). | Fig. S3; Table S58 |
| (P0)–(P4) | Conditions of the proximal reading of the bridge. | Sec. Ext. 3.1 |
| P; P.1–P.8; P.d1–P.d6 | Addendum P (NPS, V6, E1, E2, E5); its follow-ups P.1, P.2 (unseen drugs), P.3 (R1–R6), P.4 (seeds), P.5 (R7–R12, ensembles, blends), P.6 (S1–S4, stacking), P.7 (never run), P.8 (D0, D1); P.d1–P.d6 its logged deviations (among them the NPS ridge grid and centring, the withdrawn pair mask and the V6 width). | App. V |
| T; T.post | The one confirmatory test look (Addendum T); T.post: descriptive V5 contrasts from its logged per-row scores, no new look. | Table S59; App. V |
| VC; Part A, Part B | The one logged look at the sealed validation rows: Part A the predictor rows, Part B the validation plate pairs. | Table S60 |
| E1 | The plate-pair test on the development bench. | Fig. S2; Table S35 |
| E1.k, E1.r, E1.t | Follow-ups of E1: the fitted scalar $\hat{\kappa}$; the reliability scalars ($\hat{R}$, $\hat{R}_{\mathrm{well}}$, $\hat{R}\times$neural bridge); the denoisers (Wiener, KDE, score network) with cell- or well-level noise. | App. V |
| E1.f; F1–F4 | The pre-registered new-plate test; F1–F4 its four registered decisions (IDD minus subtraction, no correction, $\hat{\kappa}$ and the target-free scalar). | App. V |
| E1.g; G1, G2 | Fusion with fixed effects and its decisions; not the sci-fate arms sf-G1, sf-G2. | App. V |
| E1.dr; DR1, DR2 | The doubly robust correction and its decisions (linear − Wiener; linear − fusion). | App. V |
| E1.n; A–D | The residual denoiser (A) and the per-component denoisers (B–D). | App. V |
| E1.z | The instrument check of 2026-10-23. | App. V |
| E2, E5 | E2: the Pearson score with targets centred at the centroid of all perturbed rows of the line (the Systema-style reference); E5: W3 with each perturbed gene removed from the read-out. | App. V |
| H1–H5; H3$'$ | Hypotheses of the main pre-registration (H4, H5: the iVAE variants V0–V3); H3$'$ (Addendum A): the held-out compound Adagrasib. Addendum H (also cited as H3 in the code) adds the measured signature of V5. | App. V |
| B, B2, C2, D, D.1, D3, I.1–I.3, M.2 | Settings and inner-split addenda: B the published-model comparison and the ridge $\lambda$; B2 the Kronecker skeleton (V5k); C2 dilution and V5c; D, D.1, D3 the noisy proxy, the kernel bridge and V4; I.1, I.2 the Kronecker model (uncapped, capped bench), I.3 the ESM-2 view; M.2 the $\mathrm{gap}_w$ reference audit. | App. U |
| B1.1; D1–D3 | Replicate plates; its decisions D1–D3. | Table S3; App. J.4 |
| B1.10; E-a, E-b, E-c; D1–D3 | Different well positions; its registered evaluations E-a (replicate plates), E-b (different positions) and E-c (deferred: it needs the plate-fold predictor of DYN.1); its decisions D1 (position proxy − IDD), D2 (precision weights − hard filter) and D3 (position proxy on the replicate plates; registered with a sign error). D1–D3 of B1.1 and of B1.10 are different contrasts. | App. J.4 |
| B1.x-a | The implementation amendment of B1.1 and B1.10 (failed wells, position proxies), written before their results. | Table S20 |
| DYN.0, DYN.1 | DYN.0: the five plate folds of the all-plates training bench, fixed before any expression; DYN.1: a plate-fold predictor, never built. | Table S20 |
| T9 | Causal-graph identification checks (exploratory). | App. N |

| Code | Meaning | Where |
| --- | --- | --- |
| R2.0, R2.b | Revision protocols (from 2026-11-01, after the new-plate results): R2.0 reads every plate-pair contrast with plates as clusters (post hoc on Tahoe); R2.b registers the plate-clustered test of $\Gamma = I$ on the new plates. | App. L |
| W, W.1, W.2; W3, W3.1, W3.2 | The published-benchmark addenda: W1 scGen and CPA sets (A1–A5), W2 Replogle–Nadig (B), W3 GEARS sets (C1–C5); W3.2 fixes the GEARS split seeds 1–5. | Tables S23–S25 |
| N1 | Null of a drug view: the held drugs’ similarity rows permuted. | Table S26 |
| Second screen, Prospective, Prospective A1 | The L1000 replication, the prospective test and its amendment. | App. O |

### Q Implementation Details

This appendix gives the settings, hardware and hyper-parameters of every model and the training objective of our model. It supports the main paper’s Sec. 5.4; App. P defines the symbols.

All settings below were fixed before training (pre-registration Addenda B, D, D.1, H, I.2). Variant codes (V4, V5, V5k, V6, V6$^*$, R7 and their suffixes) are keyed in App. Table S49: V5 is our model, V6 the separable variant, V6$^*$ the registered shallow separable variant and R7 our model trained longer. Linear and kernel models ran on CPU nodes of an academic cluster (name withheld for review); each neural variant ran on one CPU node (15,000 steps) and was replicated on one NVIDIA H100 GPU; each published model used one H100. Run times were not logged per run, so GPU hours are not reported. V5-ext (W1–W3) keeps the classes and losses of `plis_v4.py` with the changes each benchmark forces: unit = context, no plate correction and no kernel moment, a skeleton cross-fitted over training contexts on W1, the in-sample two-way skeleton on W2 and the cross-fitted Kronecker prediction on GEARS, and, on GEARS (one context), one control unit per step instead of four (Addendum W3-GEARS.1).

#### Training objective of our model

$$\mathcal{L} = \mathcal{L}_{\mathrm{bm}} + \sum_{k \in \{T,0,c,m\}} \kappa_k \mathcal{L}_k, \qquad \kappa_k = \mathrm{clip}\left(\overline{|\mathcal{L}_{\mathrm{bm}}|}/\overline{|\mathcal{L}_k|},\, 1,\, 100\right), \tag{S25}$$

with bars averaging ten batches at initialisation (Table S54): **bridge matching** $\mathcal{L}_{\mathrm{bm}} = \mathbb{E}\|s_r + f(z_t, t) - (z_1 - z_t)/(1 - t)\|^2$ (the regressed drift includes the skeleton) on optimally paired DMSO cells $z_0$ and treated cells $z_1$, $z_t = (1 - t)z_0 + tz_1 + \sigma\sqrt{t(1 - t)}\,\varepsilon$ with constant $\sigma$ [Shi et al., 2023, Tong et al., 2024]; the **terminal boundary** $\mathcal{L}_T$, unbiased $\mathrm{MMD}^2$ (Gaussian kernels at 0.5, 1, 2 median distances) plus the energy distance between simulated end points and observed cells [Gretton et al., 2012, Székely and Rizzo, 2013]; the **DMSO null** $\mathcal{L}_0$: the drug-off flow (separable variant: $f_0$ only) must return the control (half of a unit’s DMSO cells must reach the other half); the **far field** $\mathcal{L}_c = \mathbb{E}_\omega \mathrm{ReLU}(\langle \omega, f(\bar{z} + 3r_{\mathrm{data}}\omega)\rangle)^2$; and the **kernel proximal moment** $\mathcal{L}_m = \frac{1}{n(n-1)d} \sum_{i \neq j} e_i^\top e_j k(Z_i, Z_j)$ on standardised row residuals $e_i$, the maximum-moment form of the bridge equation (S15) [Mastouri et al., 2021]. The checkpoint with the lowest mean-shift error on a 10% hold-out of *training* rows is kept. The prediction is $\hat{\Delta}_r = \delta_r + Q\left(\bar{z}_1 - Q^\top(W_u - B_l) - s_r\right)$, with $\delta_r$ the skeleton in gene space (App. Table S48), $\hat{Y}_r = W_u + \hat{\Delta}_r$, with $\bar{z}_1$ the mean simulated end point. Earlier iVAE-based versions (V0–V3) are superseded (App. S).

**Table S54: Loss terms of our model** and the component of the original latent model that each one replaces or keeps. Theory: the result of this paper behind the term; –: none, because bridge matching is taken from earlier work [Shi et al., 2023, Tong et al., 2024] and this paper proves nothing new about it.

| Term | Condition enforced | Origin in the original latent model | Theory |
| --- | --- | --- | --- |
| $\mathcal{L}_{\mathrm{bm}}$ | path likelihood of OT-paired DMSO$\rightarrow$drug cells | Girsanov path term of the evidence bound (kept) | – |
| $\mathcal{L}_T$ | terminal law of the SDE equals the observed cells | strong-form Fokker–Planck residual ($\equiv 0$, dropped) | Obs. S11 |
| $\mathcal{L}_0$ | DMSO is stationary under the control drift | virial identities (mean part) | App. H |
| $\mathcal{L}_c$ | dissipative drift, no escape to infinity | “$\rho$ vanishes at infinity” (assumed) | Prop. S13 |
| $\mathcal{L}_m$ | proximal bridge equation | micro–macro duality (not Fisher-consistent, dropped) | Thm. S4 |

**Table S55: Hyper-parameters** (settings fixed before training; the neural, Kronecker and published models are ledger imports[L], App. X). Rows below the rule after State: the variants and comparators of the supplement; post hoc variants had their settings fixed before their own runs, not before the main results. Variant codes: App. Table S49.

| Model | Settings |
| --- | --- |
| Measurement layer | the bench plates at 5 $\mu$M (App. D), 2,000 HVG, $\log(1 + 10^4 x / \sum_{\mathrm{HVG}} x)$; rows with $\geq$10 cells; bridge PCs on line-centred training rows ($k = 20$) |
| Linear bridge | 2SLS with first-stage ridge $10^{-2}\ \mathrm{tr}(Z^\top Z)/k$; ridge on $\Gamma - I$ with $\lambda = 1 \times \mathrm{tr}(\hat{W}^\top \hat{W})/k$; two-way effects by 40 alternating means |
| Line-embedding ridge | top 10 PCs of line DMSO profiles, standardised; per-drug ridge, $\lambda$ from $\{1, \ldots, 300\}$ on a 10% training hold-out |
| Kronecker (Tahoe) | kernel ridge on the (drug, line) grid, EM imputation of missing pairs; $K_{\mathrm{drug}} = cJ + g_0 I + \sum_v w_v K_v$ (views: chemistry, target occupancy, MoA), $K_{\mathrm{line}} = cJ + b_0 I + b_1 K_l$; equal weights over the views; $\lambda \in \{0.3, 1, 3, 10\}$ (an extended grid up to 300 chose $\lambda = 10$ again), view set (the base views, or every available view), $g_0 = 1$, $b_1 \in \{0, 1\}$, chosen by $\mathrm{gap}_w$ on 10% held-out training pairs of the development bench of scGen, State and V4 (the “capped bench”; the external benchmarks use their own grids, App. Table S31) |
| Our model, V4/V5 | basis $Q$: 20 bridge PCs + 30 within-well DMSO PCs (QR); skeleton = linear bridge on 90% of training rows; drift MLP $[z/\sigma_z, t, c_r, \mathrm{ctx}_u] \to 512 \to 512 \to 50$ (SiLU); $c_r$ = drug embedding (32) + line one-hot + standardised $s_r$ (+ standardised $Q^\top a_d$ in V5); set transformer: width 64, 4 heads, 2 blocks, attention pooling, all training DMSO cells of the unit ($\leq$100); $\sigma = 0.3$ annealed as $\sigma(1 - t)$; Euler 8 steps (training) / 50 (prediction, 4 replicas); 16 rows $\times$ 64 cells per step; $\mathcal{L}_T$ on 8 rows, $\mathcal{L}_0$ on 4 units, $\mathcal{L}_c$ at $3r_{\mathrm{data}}$, $\mathcal{L}_m$ on 64 rows; MMD bandwidths $\{0.5, 1, 2\}\times$ median distance; loss scales $\kappa$ from 10 batches (V5: $\kappa_T = 89$, $\kappa_0 = 100$, $\kappa_m = 100$, $\kappa_c = 62$); Adam $10^{-3}$, clip 10; 15,000 steps; checkpoint every 1,000 on 1,417 held-out training rows; seed 20261020 |
| CPA 0.8.8 | official code; counts, NB likelihood; covariates line and plate; latent 64; $3 \times 512$ encoder/decoder; adversary $2 \times 64$; lr $3 \times 10^{-4}$; batch 2,048; $\leq$60 epochs, early stopping on CPA’s validation loss |
| scGen 2.1.0 | official code; 800 hidden, 100 latent, 2 layers, dropout 0.2; batch 2,048 (the value the code passes; its docstring said 512); $\leq$30 epochs, early stopping; latent shift with same-plate pairing; $\leq$256 source cells per row |
| State (arc-state 0.11.1) | `state_sm` (hidden 672, 4 layers, energy loss), cell sets of 64, lr $10^{-4}$, 20,000 steps; plate as batch; trained from scratch on our training groups (no pretrained checkpoint used); each unit’s DMSO cells as control pool |
| Neural bridge (NPS) | set encoder of the unit’s training DMSO cells ($\leq$200, in the 20 bridge components) and an MLP head; kernel maximum-moment objective on $Z$ (App. V); ridge $\lambda \times \mathrm{mean}_u \,\Vert \bar{w}_u \Vert^2 / K$, $\lambda \in \{10^{-4}, 10^{-3}, 10^{-2}, 10^{-1}, 1\}$ by 5-fold unit-held-out cross-fitting (1,500 steps per fold); final refit on all fit rows at the median best step. NPS skeleton: the linear skeleton with its plate correction replaced by this bridge |
| Separable V6, V6$^*$ | as V5, with the drift $f = f_0(z, t, \mathrm{ctx}_u) + f_1(z, t, c_{\mathrm{drug}})$: $f_0$ an MLP $\to 256 \to 256$ (SiLU), the only path for the unit’s DMSO set; $f_1$ adaLN residual blocks with a sinusoidal time embedding (64), conditioned on drug embedding, signature $Q^\top a_d$ and line one-hot, no unit input and no $s_r$; 6 blocks of width 256 as run (registered 512, P.d3); V6$^*$ 2 blocks; output layers and modulations start at zero; skeleton: NPS (V6, V6$^*$, V6_nosep) or linear (V6_lin); V6_nosep also feeds $\mathrm{ctx}_u$ and $s_r$ to $f_1$ |
| R1–R12, S1–S4 | optimiser, schedule and length variants of V5 / V6 and the V5+ runs: App. V, V, V (R7: V5 with the cosine schedule $10^{-3} \to 5 \times 10^{-5}$ for 25,000 steps; S1–S4 trained as R7; no R11) |
| Unseen-drug skeletons | per fold: seen drugs’ two-way effects, the held drugs’ effects by kernel ridge on the drug views (P.1) or the Kronecker posterior with the held drugs masked (P.2), and the fold’s refitted neural bridge as plate term (App. V; App. Table S30) |
| Single-step map | the network, inputs, losses and skeleton of the V5k arm with one deterministic step in training, checkpointing and prediction (noise $\sigma = 0$, so bridge matching regresses the straight optimal-transport displacement; App. P) |
| Static network | MLP $2 \times 512$ (SiLU), last layer zero, on the SDE’s row condition, the unit’s DMSO latent mean and per-dimension SD; target: the latent row mean minus the skeleton (seen drugs’ fit rows); Adam $10^{-3}$, batches of 256 rows drawn $\propto n_r$, best hold-row MSE, patience 40 epochs of 40 batches, at most 300 epochs |
| OU reference (post hoc) | Eq. (S26); $\kappa^2 \in \{0.003, 0.01, 0.03, 0.1, 0.3, 1\}$ and an out-of-fold choice; closed-form OU bridge, pairing in the $C_0^{-1}$ metric; $C_0$ the pooled within-unit DMSO covariance shrunk toward a scaled identity; everything else as the V5k arm (App. T) |
| Learned noises (post hoc) | nd: $h_\phi = \log 3 \tanh(g_\phi / \log 3)$, $g_\phi$ a small MLP with zero last layer, penalty $0.01\,\overline{h^2}$; lv / nl: $\Phi$ = quadratic + 64 log-cosh units fitted by score matching on training DMSO cells (80/20 split by unit) and frozen, with the pre-registered fallbacks to the quadratic; mobility $d = \log 4 \tanh(g_\psi / \log 4)$ (one hidden layer, zero at the start), penalties $0.01\,\overline{d^2} + 0.001\,\overline{\Vert \partial d / \partial w \Vert_F^2}$; lvk also learns $d_g$, capped at the Euler limit; otherwise the comparator’s settings (App. T.1) |
| V5-ext (W1–W3) | as V5 with the changes of the first paragraph of this appendix |

### R Inner-Split Protocol (Addenda C2, B2, P), Seed Studies and Quality Weighting

This appendix defines the inner split, the held-out training rows on which the predictors were compared during development. It also reports post hoc studies behind the main paper’s Sec. 5.4: a seed study on the inner split, a seed study on the unseen-drug folds that gives the per-seed counts of that section, and quality-weighted training.

**Rows.** Training groups only; the targets of every validation and test row are set to missing right after loading, before any fit or score. fit_all = training, non-DMSO rows with a control and $\geq$10 cells;

the hold-out is 10% of them (seed 20261020) with $\geq$20 cells (1,417 rows), the fit set the remaining 12,893 rows. $R_u$ = the unit's hold-out rows plus up to 24 of its fit rows (seed $2061 + u$), the same for every model; $\hat{s}_u$ is the mean prediction over $R_u$. $O_r$ = up to 20 training rows of the unit with $\geq$20 cells and another drug (permutation seeded by the row index).

**Models.** Drug mean (fit rows of the same drug in other lines); the linear skeleton fitted on the fit rows; V5, V5c and V5k (15,000 steps, CPU, same seeds); the Kronecker model with the capped-bench choice $\lambda = 10$, base views, $g_0 = b_1 = 1$, fitted on the fit rows (5-fold cross-fitting over (drug, line) cells for the fit rows; EM 200 iterations). Tests use the drug as unit and a paired bootstrap (2,000 draws, seed 2061).

**Table S56: Inner split** (1,417 held-out training rows, 300 drugs; Addenda C2, B2). $\mathrm{gap}_w(\hat{\delta})$: score of the unit-centred prediction (Prop. S2), 95% drug-bootstrap intervals; $\pi$: the drug-specific share $\pi_r$ of Prop. S2 (median over rows). The hold-out is also the neural checkpoint set. Per row, $\mathrm{gap}_w(\hat{p}) = \pi\,\mathrm{gap}_w(\hat{\delta}) + \epsilon$ holds exactly ($\epsilon_r$ is computed as this residual; Prop. S2 gives its form and bound); the columns are drug means and the median $\pi$, which do not multiply to $\mathrm{gap}_w(\hat{p})$ (median vs mean, and $\pi$ and $\mathrm{gap}_w(\hat{\delta})$ covary across rows). V5 is the original run ($\mathrm{gap}_w(\hat{p})$ 0.1227). The last block is the Addendum P rerun on the same rows (seed 1) with its own V5 run ($\mathrm{gap}_w(\hat{p})$ 0.1222; V5 − drug mean $-0.0036$ $[-0.0082, +0.0014]$ there vs $-0.0032$ $[-0.0078, +0.0017]$ for the original run) and the registered separable variants V6 and V6$^*$ (Table S49), which run on the skeleton with the neural-bridge plate term, not on the linear skeleton; their paired V6 and P.3 contrasts are the inner-split block of Table S59. V5k here: our model on the cross-fitted Kronecker skeleton (the inner-split meaning of Table S49). [‡]The Kronecker drug part omits the line and plate terms, which $r_{\mathrm{line}}$ and MSE also score, so its full-prediction cells are not comparable with the other rows (Table S6, note [‡]). Sources: release group `inner_cb`; the neural models' predictions and the Addendum P rerun (V5, V6, V6$^*$) are ledger imports[L].

| | | full prediction | | drug-specific | | |
|---|---|---|---|---|---|---|
| Model | Family | $r_{\mathrm{line}}$ ↑ | MSE↓ | $\mathrm{gap}_w(\hat{p})$ ↑ | $\mathrm{gap}_w(\hat{\delta})$ ↑ (unit-centred) | median $\pi$ |
| Linear proximal bridge (skeleton) | ours, linear | 0.380 | 0.0316 | 0.092 | 0.151 [0.140, 0.163] | 0.53 |
| Drug mean | simple | 0.301 | 0.0344 | 0.126 | 0.150 [0.139, 0.162] | 0.80 |
| Proximal Kronecker, drug part[‡] | ours, kernel | 0.299 | 0.0340 | 0.141 | 0.151 [0.137, 0.166] | 0.92 |
| Proximal Kronecker, full | ours, kernel | 0.385 | 0.0306 | 0.092 | 0.151 [0.137, 0.166] | 0.59 |
| **Our model V5** | ours, neural | 0.404 | 0.0293 | 0.123 | 0.190 [0.177, 0.205] | 0.56 |
| V5c: + contrastive loss | ours, neural | 0.407 | 0.0292 | 0.129 | 0.194 [0.180, 0.209] | 0.58 |
| V5k: Kronecker skeleton | ours, neural | 0.408 | 0.0289 | 0.125 | 0.185 [0.171, 0.201] | 0.63 |
| *Addendum P rerun (seed 1): the registered separable variants* | | | | | | |
| Our model V5 (rerun) | ours, neural | 0.404 | 0.0293 | 0.122 | 0.190 [0.177, 0.204] | 0.55 |
| V6: separable drift | ours, neural | 0.389 | 0.0301 | 0.104 | 0.172 [0.159, 0.185] | 0.53 |
| V6$^*$: shallow separable drift | ours, neural | 0.393 | 0.0300 | 0.110 | 0.178 [0.165, 0.192] | 0.54 |

**Known biases (accepted before running).** The hold-out is also the neural checkpoint set (16 checkpoints by hold-out MSE), which favours V5, V5c and V5k over the non-neural models; the skeleton's 10-component basis uses all training rows; the Kronecker hyper-parameters were chosen on a training hold-out that may overlap this one, with the $\mathrm{gap}_w$ reference set of Sec. Ext. 7.

**Seed study (post hoc).** After the release build we asked whether more training seeds change the predictor's results. Nothing in this study was pre-specified, and only training rows were scored (no validation or test row). Our model (V5) was trained with 5 seeds on the inner split above, with the hold-out rows fixed (new runs of the release-repository port of V5; the V5 of Table S56 is an earlier, separate run). As for Table S56, the hold-out rows also choose each run's checkpoint (by hold-out MSE), which favours our model over the drug mean and the skeleton. Its scores vary little across seeds: the standard deviation over seeds is 0.0010 for $r_{\mathrm{line}}$, 0.0012 for $\mathrm{gap}_w$ and 0.0011 for $\mathrm{gap}_w(\hat{\delta})$ (Table S57). An ensemble that averages the predicted shifts of the seeds scores slightly higher than the mean of single seeds, and it changes little beyond a few seeds (rows 'ensemble, $k$' of Table S57). No point ranking changes across seeds. The ensemble beats the drug mean on $r_{\mathrm{line}}$, MSE and $\mathrm{gap}_w(\hat{\delta})$ and ties it on $\mathrm{gap}_w$, and it beats the linear skeleton on every metric. Against the drug mean on $\mathrm{gap}_w$, every seed but one ties; the remaining seed is lower, with an interval below 0 ($-0.006$ $[-0.010, -0.001]$). The same study on the unseen-drug folds follows the table (Table S58).

**Table S57: Seed study on the inner split** (post hoc; training rows only; same rows and references as Table S56). Our model: each training seed (rows seed 1 to seed 5), then the mean and standard deviation (SD) over the 5 seeds. Ensemble of $k$ seeds: the predicted shifts averaged over the first $k$ seeds. Differences: ensemble of all seeds, or each single seed, minus the reference, with 95% paired drug-bootstrap intervals; MSE: lower is better; its standard deviation over seeds rounds to zero at the printed precision. $\text{gap}_w(\hat{\delta})$: the unit-centred score of Prop. S2.

| | $r_{\text{line}}$ | MSE | $\text{gap}_w$ | $\text{gap}_w(\hat{\delta})$ |
|---|---|---|---|---|
| drug mean | 0.301 | 0.0344 | 0.126 | 0.150 |
| linear skeleton | 0.380 | 0.0316 | 0.092 | 0.151 |
| seed 1 | 0.404 | 0.0293 | 0.123 | 0.190 |
| seed 2 | 0.403 | 0.0294 | 0.121 | 0.188 |
| seed 3 | 0.404 | 0.0293 | 0.123 | 0.191 |
| seed 4 | 0.402 | 0.0294 | 0.120 | 0.189 |
| seed 5 | 0.403 | 0.0294 | 0.122 | 0.190 |
| single seeds, mean | 0.403 | 0.0294 | 0.122 | 0.190 |
| single seeds, SD | 0.0010 | 0.0000 | 0.0012 | 0.0011 |
| ensemble, $k = 3$ | 0.407 | 0.0290 | 0.125 | 0.196 |
| ensemble, $k = 5$ | 0.407 | 0.0289 | 0.125 | 0.197 |
| ensemble − drug mean | $+0.106$<br>$[+0.102, +0.111]$ | $-0.0055$<br>$[-0.0061, -0.0050]$ | $-0.001$<br>$[-0.005, +0.004]$ | $+0.047$<br>$[+0.042, +0.052]$ |
| ensemble − skeleton | $+0.027$<br>$[+0.024, +0.031]$ | $-0.0027$<br>$[-0.0031, -0.0023]$ | $+0.033$<br>$[+0.029, +0.038]$ | $+0.046$<br>$[+0.041, +0.051]$ |
| seed 1 − drug mean | $+0.103$<br>$[+0.098, +0.108]$ | $-0.0051$<br>$[-0.0057, -0.0046]$ | $-0.003$<br>$[-0.008, +0.002]$ | $+0.041$<br>$[+0.036, +0.046]$ |
| seed 2 − drug mean | $+0.101$<br>$[+0.097, +0.106]$ | $-0.0050$<br>$[-0.0056, -0.0045]$ | $-0.004$<br>$[-0.009, +0.001]$ | $+0.039$<br>$[+0.034, +0.044]$ |
| seed 3 − drug mean | $+0.103$<br>$[+0.098, +0.108]$ | $-0.0051$<br>$[-0.0057, -0.0046]$ | $-0.003$<br>$[-0.007, +0.002]$ | $+0.041$<br>$[+0.036, +0.046]$ |
| seed 4 − drug mean | $+0.101$<br>$[+0.096, +0.106]$ | $-0.0050$<br>$[-0.0056, -0.0045]$ | $-0.006$<br>$[-0.010, -0.001]$ | $+0.039$<br>$[+0.035, +0.044]$ |
| seed 5 − drug mean | $+0.102$<br>$[+0.098, +0.107]$ | $-0.0050$<br>$[-0.0056, -0.0046]$ | $-0.004$<br>$[-0.008, +0.001]$ | $+0.040$<br>$[+0.035, +0.045]$ |

**Seed study on unseen drugs (post hoc).** Our model on unseen drugs (V5k, Table S49) was trained with 4 seeds on every leave-drug-group-out fold of Sec. Ext. 6.7, and the energy-distance contrasts of Fig. S3 were scored per seed on the training rows of the held-out drugs (primary drug set; Table S58); nothing in this part was pre-specified, and no validation or test row was read. *Per seed.* The model's cells beat the shifted control cloud in 4/4 seeds, with the larger part of the gain in the mean in each (4/4) and the cloud part below zero in each (4/4); they beat the model with every drug input permuted (4/4), tie the model with its drug embedding permuted (4/4) and lose to the model with the drug-free unit offset in its skeleton (4/4; seed average $+0.0269$ $[+0.0218, +0.0321]$). Against the maps without dynamics the seed average beats the static mean network and the single-step map ($-0.0044$ $[-0.0075, -0.0013]$), but the interval of a single seed excludes zero in only 2/4 and 1/4 seeds. Every comparison is paired within a seed: the static network is refit per seed, and the single-step map and the offset model, first trained for seed 1 only, were later trained for seeds 2–4 as well (post hoc), so each seed's contrast is taken row by row against that seed's own comparator run, in the seed's latent basis. *Seed spread.* The point estimates favour the model in every seed against both maps without dynamics. The energy distance of the model's cells varies across seeds with a standard deviation of 0.0023, below the margins over the static network and of the same order as the paired margins over the single-step map in seeds 2–4: what changes from seed to seed is whether an interval as wide as the margin excludes zero, not the sign. *Ensemble.* The simulated cells were not stored, so an ensemble of the seeds can be scored only through its mean: moving the unit's control cells to the ensemble's predicted mean instead of a single seed's changes their energy distance by $-0.0286$ (ensemble minus the average over seeds); on the mean-shift scores the ensemble beats the drug mean on $\text{gap}_w$ ($+0.009$ $[+0.004, +0.014]$) and ties kernel ridge on $\text{gap}_w(\hat{\delta})$ ($+0.004$ $[-0.002, +0.010]$). *By convention.* On unseen drugs the drug mean is the zero-drug skeleton plus the unweighted mean effect $\hat{a}_d$ of the fold's seen drugs, the same predicted drug effect for every held drug (not the drug's own mean shift, as on the Tahoe bench of Table S6); the zero-drug shift is the fold's skeleton with the drug effect set to zero (the line effect plus the fold's neural-bridge plate term). Both are therefore constant within a unit, so their unit-centred $\mathrm{gap}_w(\hat{\delta})$ is undefined (the scorer returns no value); with it set to 0 *by convention*, the model minus either baseline is the model's own $\mathrm{gap}_w(\hat{\delta})$, $+0.026$ $[+0.017, +0.035]$ on the seed average and above zero in every seed (last row of Table S58). This is a convention value, not a scored contrast: kernel ridge reaches the same $\mathrm{gap}_w(\hat{\delta})$ (0.026), and the model ties it ($-0.000$ $[-0.006, +0.005]$).

**Table S58: Seed study on unseen drugs** (post hoc; training rows of the held-out drugs; primary drug set of Fig. S3, drugs pooled over the folds). Energy distance of the model's simulated cells minus that of the comparator (lower is better), per training seed, every contrast paired row by row within its seed, and for the seed average of the per-row contrasts, the latter with its 95% paired drug-bootstrap interval. P1: the control cloud shifted to the kernel-ridge mean, split exactly into the mean part P1a and the cloud part P1b; P2, P3: the model with its drug embedding, or every drug input, permuted (App. P). Model: V5k in its unseen-drug meaning (Table S49: the kernel-ridge drug regression plus the fold's refitted neural bridge as skeleton), retrained per seed with the release-repository port. Static network: refit per seed in that seed's basis. $^\dagger$Trained for every seed, seeds 2–4 post hoc after the other rows; each of the 4 seeds is paired with its own comparator run (row by row, in the seed's latent basis), and each seed's cell gives its 95% paired drug-bootstrap interval below the point estimate. V5_krr_uo: our model trained with the drug-free unit offset $o_u$ in its skeleton (Table S49); it is not the comparator “krr + offset of the unit” of Fig. S3 (the control cells moved to the drug regression's mean plus $o_u$, no dynamics), which was scored for seed 1 only and has no row here. Verdict: that of Fig. S3 for the model; seeds: the number of seeds whose own interval gives it. Seeds 1–2 are the runs behind Fig. S3, whose rows average them (single-step map and both drug-free-offset rows: seed 1). Last row: $\mathrm{gap}_w(\hat{\delta})$ (higher is better) minus that of the drug mean, BY CONVENTION (the drug mean's undefined value set to 0), so the model's own $\mathrm{gap}_w(\hat{\delta})$; not a scored contrast (—: hence no seed count). Drug mean here: the mean effect of the fold's seen drugs, the same for every held drug (text above).

| model − comparator | verdict | seed 1 | seed 2 | seed 3 | seed 4 | seed average | seeds |
|---|---|---|---|---|---|---|---|
| P1: shifted control cloud | win | $-0.0637$ | $-0.0613$ | $-0.0605$ | $-0.0578$ | $-0.0608$<br>$[-0.0774, -0.0438]$ | 4/4 |
| P1a: mean part | win | $-0.0590$ | $-0.0573$ | $-0.0558$ | $-0.0530$ | $-0.0563$<br>$[-0.0727, -0.0391]$ | 4/4 |
| P1b: cloud part | win | $-0.0046$ | $-0.0040$ | $-0.0047$ | $-0.0047$ | $-0.0045$<br>$[-0.0053, -0.0037]$ | 4/4 |
| P2: drug embedding permuted | tie | $+0.0011$ | $+0.0017$ | $+0.0013$ | $+0.0005$ | $+0.0012$<br>$[-0.0091, +0.0124]$ | 4/4 |
| P3: all drug inputs permuted | win | $-0.0437$ | $-0.0413$ | $-0.0418$ | $-0.0381$ | $-0.0412$<br>$[-0.0642, -0.0221]$ | 4/4 |
| static mean network | win | $-0.0146$ | $-0.0076$ | $-0.0071$ | $-0.0104$ | $-0.0099$<br>$[-0.0189, -0.0007]$ | 2/4 |
| single-step map$^\dagger$ | win | $-0.0098$<br>$[-0.0173, -0.0030]$ | $-0.0024$<br>$[-0.0081, +0.0038]$ | $-0.0036$<br>$[-0.0092, +0.0016]$ | $-0.0017$<br>$[-0.0065, +0.0035]$ | $-0.0044$<br>$[-0.0075, -0.0013]$ | 1/4 |
| V5_krr_uo (unit offset)$^\dagger$ | loss | $+0.0269$<br>$[+0.0202, +0.0339]$ | $+0.0234$<br>$[+0.0155, +0.0310]$ | $+0.0274$<br>$[+0.0209, +0.0336]$ | $+0.0296$<br>$[+0.0236, +0.0362]$ | $+0.0269$<br>$[+0.0218, +0.0321]$ | 4/4 |
| $\mathrm{gap}_w(\hat{\delta})$ − drug mean | by convention | $+0.027$ | $+0.026$ | $+0.026$ | $+0.024$ | $+0.026$<br>$[+0.017, +0.035]$ | — |

**Quality-weighted training (post hoc).** We asked whether the predictor improves if it relies less on units whose DMSO reading is noisy. The study is post hoc and exploratory and uses the inner split of Table S57 only (training rows; no unseen-drug fold, validation or test row); its weight, arms, metrics and verdict rule were written down before any weighted run. *Weight.* For unit $u$, let $m_{u1}, m_{u2}$ be the mean latent states of its two training DMSO wells in the first $K = 20$ latent coordinates and $n_{u1}, n_{u2}$ their cell counts. The noise variance of its reading $\bar{W}_u = (n_{u1}m_{u1} + n_{u2}m_{u2})/(n_{u1} + n_{u2})$ is estimated as in the two-well noise model of Sec. Ext. 3.2, but per unit rather than pooled over the line:

$$\sigma_u^2 = \|m_{u1} - m_{u2}\|^2 \, \frac{n_{u1}^2 + n_{u2}^2}{2(n_{u1} + n_{u2})^2} \qquad \left( = \tfrac{1}{4}\|m_{u1} - m_{u2}\|^2 \text{ for } n_{u1} = n_{u2} \right).$$

The weight $w_u \propto 1/\sigma_u^2$ is scaled to mean 1 over the units with fit rows, clipped to $[0.2, 5]$ and scaled to mean 1 again, which can move a weight slightly outside the clip range (all 300 units have two wells; 30 weights were clipped at the lower bound and 1 at the upper; range 0.201 to 5.02, median 0.812). It enters as a sampling weight: the training batches draw fit row $r$ with probability proportional to

$n_r w_{u(r)}$ instead of $n_r$ ($n_r$ its cells), which reweights every loss term computed on these batches; the DMSO-null and moment terms, drawn uniformly, are unchanged, and everything else is our model V5 of Table S57, with the same seeds and checkpoint rule. In effect the weight down-weights plates 6 and 13 (mean weight 0.39 and 0.64, against 1.11–1.35 on the other plates; total-variation distance between the weighted and the unweighted row-sampling distributions 0.26). *Result* (weighted minus unweighted, paired by seed, mean $\pm$ standard deviation over 5 seeds). The primary metric, the latent squared error of the predicted mean shift on the rows $R_u$ defined above (hold-out rows plus some fit rows, so partly in sample), rises by $+0.0110 \pm 0.0035$ and is higher for each of the 5 seeds, about 4.9 times the standard deviation of the unweighted arm over seeds (0.0023); by the rule fixed in advance the weighted arm is worse. The hold-out MSE that selects the checkpoints also rises ($+0.0070 \pm 0.0028$, on every seed). On the scores of Table S57, $r_{\text{line}}$ ($-0.0008 \pm 0.0010$) and $\text{gap}_w$ ($+0.0001 \pm 0.0011$) move by less than one seed standard deviation of the unweighted arm (0.0010 and 0.0012), although the drug-bootstrap interval of the seed-averaged $r_{\text{line}}$ difference lies just below zero ($-0.00080$ $[-0.00166, -0.00002]$, 300 drugs); $\text{gap}_w(\hat{\delta})$ is slightly lower ($-0.0017 \pm 0.0010$, on every seed; drug bootstrap $-0.00173$ $[-0.00283, -0.00070]$), and the scorer's MSE slightly higher ($+0.00012$ $[+0.00005, +0.00018]$). *Reading* (a conjecture, not tested): the DMSO well-to-well spread of a unit is not what limits the predictor's error, and the down-weighted plates are still scored, so fitting them less well costs more than the less noisy units gain.

### S Predictor Results in Full

This appendix gives the predictor's results in full and supports the main paper's Sec. 5.4 and its longer version, App. A.6: how the predictor scores on the development-validation rows and on the sealed test, which part of the model carries the score, and how it does on unseen drugs and on published benchmarks. The readings come first, then every predictor table. The original latent model named in Apps. H and Q is the set of variants V0–V3 described at the end.

#### S.1 Held-out Tahoe rows in detail

**Our model: the highest point estimate on full prediction, not on drug specificity (pre-registered on development data).** It reaches $r_{\text{line}} = 0.400$ and MSE 0.0292 (Table S6; against the drug mean $+0.102$ $[+0.097, +0.106]$ and $-0.0049$ $[-0.0054, -0.0043]$). In point estimate it does better than CPA, scGen and State on both metrics (higher $r_{\text{line}}$, lower MSE), with no paired interval against them. The ablation of its predecessor V4 without the kernel proximal moment prints the same $r_{\text{line}}$ (next paragraph). Names that contain “proximal” (the linear and neural proximal bridges, the proximal Kronecker model, the kernel proximal moment loss) are those of the registered runs; they come from the proximal reading of the bridge (Sec. Ext. 3.1) and name plate-level bias estimators and a loss built on them, not a separate proximal method. On the raw drug-specific score it trails the drug mean ($-0.0066$ $[-0.0111, -0.0022]$), while the Kronecker drug part and scGen lead; the Kronecker drug part scores far above its full output (0.148 vs 0.093), the signature of dilution (Prop. S2). On the inner split its unit-centred prediction scores 0.190 against the drug mean's 0.150 ($+0.041$ $[+0.036, +0.046]$). Systema's centring keeps the plate in every target (App. Cor. S7), so it rewards a prediction for getting the plate right.

**The boundary losses carry the neural part.** Without the boundary losses (the terminal loss $\mathcal{L}_T$, the DMSO-null loss $\mathcal{L}_0$ and the far-field loss $\mathcal{L}_c$; run V4_nobc), V4 (our model without the measured signature) collapses to its skeleton ($r_{\text{line}}$ 0.377, $\text{gap}_w$ 0.090, the skeleton's own values, vs 0.399 and 0.118 for V4 with them), whereas dropping the kernel proximal moment changes nothing (0.400, 0.120; App. Table S63; one seed each).

**The registered separable variant scored lower.** On the inner split both pre-registered predictions were not supported (minus our model $-0.0181$ $[-0.0213, -0.0151]$, predicted between 0 and $+0.01$; minus the drug mean $-0.0217$ $[-0.0264, -0.0169]$, predicted no difference), and in the one sealed-test look the chosen variant ($\text{V6}^*$, its shallow version) had a lower $\text{gap}_w$ than both references (minus our model $-0.0163$ $[-0.0191, -0.0137]$; minus the drug mean $-0.0228$ $[-0.0282, -0.0177]$; App. Table S59). Post hoc, from the logged rows of the look, our model scores above every skeleton on every metric (linear skeleton $+0.0301$ $[+0.0256, +0.0345]$) and keeps a higher $r_{\text{line}}$ and lower MSE than the drug mean, but a lower $\text{gap}_w$ ($-0.0065$ $[-0.0116, -0.0012]$).

**Longer training and a contrastive loss (exploratory).** Our model was under-trained: longer training (the longer-trained model, code R7 in App. Q: 25,000 instead of 15,000 steps, with a cosine learning-rate schedule instead of a constant rate) lifts it on every metric ($\mathrm{gap}_w$ $+0.0072$ $[+0.0054, +0.0090]$; the schedule alone gives $+0.0021$ $[+0.0008, +0.0034]$ and the extra steps $+0.0051$ $[+0.0038, +0.0065]$, App. Table S59) and brings it level with the drug mean on $\mathrm{gap}_w$ ($+0.0036$ $[-0.0011, +0.0088]$). Adding a contrastive loss gives the first single model above the drug mean on $\mathrm{gap}_w$ ($+0.0052$ $[+0.0004, +0.0103]$; best of the runs S1–S4, seed 1). Blending with the Kronecker drug part improves on the drug mean on every metric but has a lower $r_{\mathrm{line}}$ and higher MSE than the model itself; it gains through the share $\pi$ of the dilution law, not a better drug-specific direction (App. V).

**The one look at the validation rows after their seal.** The longer-trained model was scored once (pre-registered, 2026-10-23; App. Table S60; look ledger, Table S76). Its three-seed ensemble shows no clear difference from the drug mean on $\mathrm{gap}_w$; the blend with the Kronecker drug part improves on the drug mean on every metric; the ensemble has a higher $r_{\mathrm{line}}$ and lower MSE than scGen, CPA and State (scGen keeps a higher $\mathrm{gap}_w$; every logged contrast with them: Table S61). On validation plate pairs identify-then-denoise has a lower relative error than the neural bridge and no clear difference from $\hat{\kappa}$. Caveats: the rows were used in design before the seal; the plate pairs share plates with development.

#### S.2 Unseen drugs and published benchmarks in detail

For unseen drugs the skeleton carries the gain: kernel ridge on drug views scores above a zero-drug skeleton ($+0.0057$ $[+0.0026, +0.0091]$ on $\mathrm{gap}_w$), the Kronecker posterior above kernel ridge ($+0.0072$ $[+0.0046, +0.0101]$), and the SDE adds no clear gain ($+0.0018$ $[-0.0017, +0.0049]$). A protein-language-model view of the targets helps ($+0.018$ $[+0.011, +0.026]$ over the global mean) but adds nothing beyond the targets themselves (stacked with them it scores slightly lower, $-0.0030$ $[-0.0060, -0.0001]$; App. V). On published benchmarks the Kronecker model scores above the perturbation mean on scGen/CPA context transfer ($+0.034$ $[+0.021, +0.049]$) and on GEARS’ unseen genes ($+0.164$ $[+0.157, +0.172]$), and slightly below the additive model on Norman pairs ($-0.0171$ $[-0.0331, -0.0001]$); our model shows no clear difference from the perturbation mean on context transfer and is below it on Replogle–Nadig $\mathrm{gap}_w$ (App. Table S64). Run post hoc on their own benchmarks (descriptive, in no decision), CPA scores below the perturbation mean on every W1 set (Table S66), and State scores below it on Replogle–Nadig $\mathrm{gap}_w$, top-50 $r$ and discrimination in both its runs; its longer run beats it on $r$ and MSE, its first run only on MSE (Table S67); point estimates.

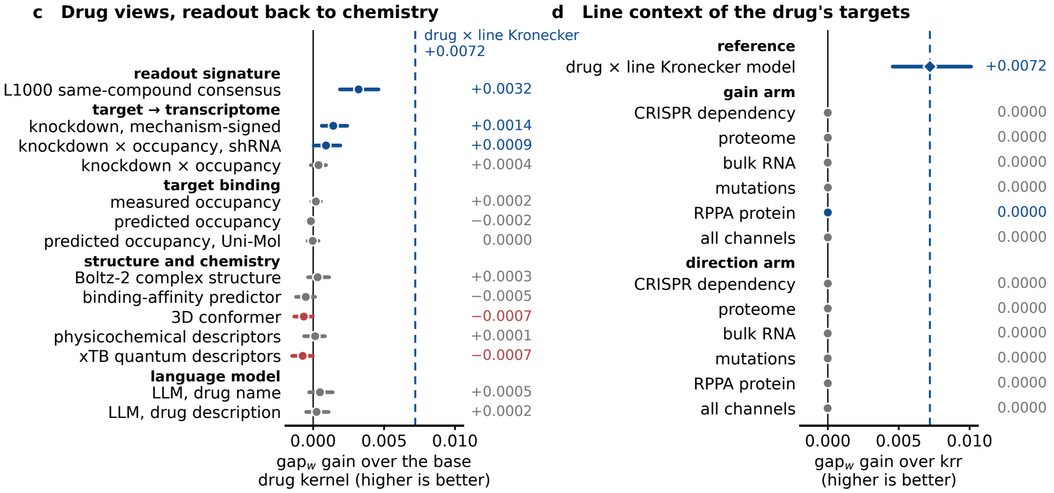


**Figure S9: Unseen drugs: drug views and line context** (panels (c,d) of Fig. S3; same folds, primary drug set and intervals). (c) Drug views ordered from the readout back to chemistry: $\mathrm{gap}_w$ gain of the base drug kernel plus a view over the base kernel; dashed: the drug $\times$ line Kronecker model. Base drug kernel: the kernel of the drug regression (krr), $J$ plus the mean of the target-occupancy, chemical-fingerprint and mechanism-of-action kernels; a view enters as one more kernel in that mean. Knockdown views: per drug, the occupancy-weighted mean of its targets’ knockdown signatures (LINCS L1000), with CRISPR-knockout signatures (“knockdown $\times$ occupancy”) or shRNA signatures (“knockdown $\times$ occupancy, shRNA”); “mechanism-signed”: knockout signatures for loss-of-function targets and overexpression signatures for gain-of-function targets. (d) Target-mediated line context: $\mathrm{gap}_w$ gain of the drug regression plus a context term over the regression, with the Kronecker model as reference row and line, on the axis of (c). With $c(l,t)$ the line’s z-scored state of target $t$ and $\mathrm{occ}(d,t)$ the drug’s normalised occupancy, the gain arm adds $\gamma\, s(d,l)\, \hat{a}_d$, $s(d,l)$ the standardised $\sum_t \mathrm{occ}(d,t)\, c(l,t)$ (the drug effect scaled by the line’s state of the drug’s targets); the direction arm adds $\beta \sum_t \mathrm{occ}(d,t)\, c(l,t)\, v_t$, $v_t$ the target-response directions of a ridge regression of the seen drugs’ effects on their occupancies; $\gamma$ and $\beta$ by least squares on the seen drugs’ fit-row residuals. *Result.* Drug views help only near the readout. The baseline state of the drug’s targets in each line does not improve specificity in these linear forms, while a drug $\times$ line interaction model does. Exploratory.

#### S.3 Every predictor table and benchmark

**Table S59: What predicts held-out rows.** Paired differences over drugs with 95% intervals (MSE: lower is better); the table prints no decision labels (the registered decisions and their outcomes: Tables S77 and S79). Separable: the separable-drift variant V6; *its shallow version V6*, chosen mechanically before the look; both run on the skeleton with the neural-bridge plate term, not on the linear skeleton (Table S49; App. V). Registered rows: the $\text{gap}_w$ cell is the registered decision, the $r_{\text{line}}$ and MSE cells are its pre-registered secondary contrasts (Addendum P on the inner split, the test look on the sealed test). †Post hoc: descriptive or exploratory, not a decision; the inner-split rows are scored on the rows that also pick the checkpoints. The neural and Kronecker skeletons give the same signs and interval conclusions as the linear skeleton (App. V). Runs (seed 1 unless an ensemble; App. V, V and V): R4 is our model with a cosine learning-rate schedule instead of a constant rate, for the same 15k steps; R5 is V6 with the cosine schedule and a lower learning rate (its value: App. V); R7, the longer-trained model, is R4 trained for 25,000 steps, so R7 − our model combines the schedule (R4 − our model) and the longer training (R7 − R4); S1 is V5c (our model plus the unit-centred contrastive loss) trained as R7. ‡Cross-fitted blend $(1 - w)M + w$ Kronecker drug part, $M$ the single-seed R7 model, $w$ per drug fold from the other folds ($w$ by fold: 0.7, 0.7, 0.7, 0.7, 0.7). §The Kronecker drug part omits the line and plate terms, which $r_{\text{line}}$ and MSE also score, so these cells do not compare like with like (Table S6, note ‡). Sources: ledger imports[L] (test look, P runs) and release groups `inner_cb`, `inner_p6` (App. X); every row is read from these logged files (no new run).

| Contrast | $\text{gap}_w$ ↑ (drug-specific) | $r_{\text{line}}$ ↑ | MSE↓ |
| --- | --- | --- | --- |
| *Sealed test, one look (1,601 rows, 296 drugs; salt twins excluded)* | | | |
| Separable* − Our model (registered) | −0.0163 [-0.0191, -0.0137] | −0.015 [-0.016, -0.013] | +0.0007 [+0.0006, +0.0008] |
| Separable* − drug mean (registered) | −0.0228 [-0.0282, -0.0177] | +0.089 [+0.085, +0.093] | −0.0043 [-0.0049, -0.0038] |
| Our model − drug mean† | −0.0065 [-0.0116, -0.0012] | +0.104 [+0.099, +0.109] | −0.0051 [-0.0057, -0.0045] |
| Our model − linear skeleton† | +0.0301 [+0.0256, +0.0345] | +0.024 [+0.021, +0.028] | −0.0023 [-0.0027, -0.0019] |
| Our model − Kronecker drug part†§ | −0.0251 [-0.0312, -0.0191] | +0.105 [+0.099, +0.110] | −0.0044 [-0.0049, -0.0040] |
| *Inner split, development (1,417 rows, 300 drugs)* | | | |
| Separable − Our model (registered) | −0.0181 [-0.0213, -0.0151] | −0.015 [-0.017, -0.013] | +0.0007 [+0.0006, +0.0008] |
| Separable − drug mean (registered) | −0.0217 [-0.0264, -0.0169] | +0.088 [+0.083, +0.092] | −0.0043 [-0.0049, -0.0039] |
| Separable, P.3 learning-rate run R5 − Our model† | −0.0030 [-0.0052, -0.0009] | −0.0009 [-0.0022, +0.0004] | −0.00015 [-0.00028, -0.00004] |
| R4 (15k steps, cosine) − Our model (15k steps, constant)† | +0.0021 [+0.0008, +0.0034] | +0.003 [+0.002, +0.004] | −0.0003 [-0.0004, -0.0002] |
| R7 (25k steps, cosine) − R4 (15k steps, cosine)† | +0.0051 [+0.0038, +0.0065] | +0.003 [+0.002, +0.004] | −0.0002 [-0.0003, -0.0001] |
| R7 (25k steps, cosine) − Our model (15k steps, constant)† | +0.0072 [+0.0054, +0.0090] | +0.006 [+0.005, +0.008] | −0.0005 [-0.0006, -0.0004] |
| R7 − drug mean† | +0.0036 [-0.0011, +0.0088] | +0.109 [+0.104, +0.114] | −0.0056 [-0.0062, -0.0050] |
| S1 (V5c trained as R7) − drug mean† | +0.0052 [+0.0004, +0.0103] | +0.108 [+0.104, +0.114] | −0.0054 [-0.0061, -0.0048] |
| R7, three-seed ensemble − drug mean† | +0.00492 [-0.00003, +0.01019] | +0.111 [+0.107, +0.116] | −0.0058 [-0.0066, -0.0053] |
| Blend‡ − drug mean† | +0.0269 [+0.0225, +0.0319] | +0.045 [+0.042, +0.049] | −0.0034 [-0.0041, -0.0030] |
| Blend‡ − R7† | +0.0234 [+0.0196, +0.0272] | −0.064 [-0.068, -0.060] | +0.0021 [+0.0019, +0.0024] |

**Table S60: One look at the sealed validation rows** (pre-registered; 1,601 rows, 294 drugs, salt twins excluded; plate pairs: 280 pairs, 56 drugs). Paired differences with 95% drug-bootstrap intervals (App. S.1); the one logged look after the seal, on 2026-10-23 (Table S76). Every predictor contrast of the look's primary analysis (salt twins excluded) is shown, none scored later (the look logged the same contrasts on all scored rows, salt twins included, not shown here): the $\text{gap}_w$ cells of ensemble − drug mean and of ensemble − our model, every cell of blend − drug mean and the $r_{\text{line}}$ and MSE cells of the published-model rows are registered decisions; every other cell is a pre-registered secondary contrast of the same look (Ensemble − scGen on $\text{gap}_w$ among them). Ensemble: R7 (our model trained for 25,000 steps with a cosine learning-rate schedule; Table S59), three seeds averaged; single seed: its seed 1; our model, 15k steps: our model V5 as in Table S6; blend: $(1 - w)\times$ensemble $+ w\times$Kronecker drug part with $w = 0.700$, frozen before the look. $\text{gap}_w^{\text{spec}}$: $\text{gap}_w$ of the unit-centred prediction. Plate pairs: relative error, lower is better. **Caveats:** these rows were used during design before the seal, and the plate pairs share plates with the development pairs. Source: ledger import[L] of the validation scores (App. X).

| Contrast | $\text{gap}_w$ ↑ | $\text{gap}_w^{\text{spec}}$ ↑ | $r_{\text{line}}$ ↑ | MSE↓ |
| --- | --- | --- | --- | --- |
| Ensemble − drug mean | −0.00036 [−0.00566, +0.00493] | +0.04182 [+0.03664, +0.04747] | +0.10997 [+0.10500, +0.11504] | −0.00555 [−0.00621, −0.00492] |
| Ensemble − our model, 15k steps | +0.00603 [+0.00478, +0.00738] | +0.00766 [+0.00638, +0.00900] | +0.00756 [+0.00663, +0.00864] | −0.00067 [−0.00079, −0.00056] |
| Single seed − drug mean | −0.00259 [−0.00780, +0.00253] | +0.03641 [+0.03115, +0.04198] | +0.10708 [+0.10210, +0.11193] | −0.00526 [−0.00589, −0.00465] |
| Single seed − our model, 15k steps | +0.00379 [+0.00240, +0.00523] | +0.00226 [+0.00078, +0.00376] | +0.00468 [+0.00369, +0.00575] | −0.00038 [−0.00047, −0.00029] |
| Blend − drug mean | +0.02782 [+0.02372, +0.03186] | +0.02893 [+0.02510, +0.03319] | +0.04563 [+0.04265, +0.04886] | −0.00341 [−0.00384, −0.00301] |
| Blend − our model, 15k steps | +0.03420 [+0.03123, +0.03732] | −0.00523 [−0.00808, −0.00253] | −0.05677 [−0.06029, −0.05318] | +0.00147 [+0.00127, +0.00169] |
| Ensemble − scGen | −0.02852 [−0.03441, −0.02254] | +0.01096 [+0.00652, +0.01559] | +0.12475 [+0.11919, +0.13054] | −0.00486 [−0.00545, −0.00432] |
| Ensemble − CPA | +0.11481 [+0.10325, +0.12669] | +0.17042 [+0.15715, +0.18341] | +0.17500 [+0.16260, +0.18813] | −0.00876 [−0.01028, −0.00744] |
| Ensemble − State | +0.02092 [+0.01254, +0.02875] | +0.04126 [+0.03385, +0.04888] | +0.11834 [+0.11086, +0.12550] | −0.00853 [−0.00904, −0.00802] |
| *Plate pairs (relative error)* | | | | |
| Identify-then-denoise − neural bridge | −0.15270 [−0.21579, −0.09228] | | | |
| Identify-then-denoise − fitted scalar $\hat{\kappa}$ | −0.03996 [−0.08465, +0.00099] | | | |

**Table S61: All logged contrasts of the ensemble against the published models** (pre-registered look, 2026-10-23; the 1,601 rows of 294 drugs of Table S60). Paired differences, ensemble minus model, with 95% paired drug-bootstrap intervals; scores: means over drugs with 95% drug-bootstrap intervals. $r_{\mathrm{line}}$ and MSE are registered decisions of the look, $\mathrm{gap}_w$ and $\mathrm{gap}_w^{\mathrm{spec}}$ its pre-registered secondary contrasts. Ensemble: R7 (our model trained for 25,000 steps with a cosine learning-rate schedule; Table S59), three seeds averaged. **Caveats:** the dilution caveat logged with the look (Prop. S2): $\mathrm{gap}_w$ rewards the drug-wide shift, so a model that predicts mostly the shared drug effect, such as scGen, can score a high $\mathrm{gap}_w$ without a good line-specific direction; $\mathrm{gap}_w^{\mathrm{spec}}$, the $\mathrm{gap}_w$ of the unit-centred prediction, scores the row's own direction. CPA and State chose their stopping point by their loss on these validation groups (CPA by early stopping, State by `best.ckpt`; Table S28), which can only favour them; scGen stopped early on a hold-out of its training cells. None of the published models was scored on the sealed test. As in Table S60, these rows were used during design before the seal. Source: ledger import[L] of the validation scores (App. X).

| | $\mathrm{gap}_w$ ↑ | $\mathrm{gap}_w^{\mathrm{spec}}$ ↑ | $r_{\mathrm{line}}$ ↑ | MSE↓ |
| --- | --- | --- | --- | --- |
| *Paired differences: ensemble minus published model* | | | | |
| Ensemble − scGen | −0.029 [−0.034, −0.023] | +0.011 [+0.007, +0.016] | +0.125 [+0.119, +0.131] | −0.0049 [−0.0055, −0.0043] |
| Ensemble − CPA | +0.115 [+0.103, +0.127] | +0.170 [+0.157, +0.183] | +0.175 [+0.163, +0.188] | −0.0088 [−0.0103, −0.0074] |
| Ensemble − State | +0.021 [+0.013, +0.029] | +0.041 [+0.034, +0.049] | +0.118 [+0.111, +0.125] | −0.0085 [−0.0090, −0.0080] |
| *Scores: means over drugs* | | | | |
| Ensemble | 0.128 [0.114, 0.143] | 0.185 [0.171, 0.200] | 0.406 [0.394, 0.419] | 0.0287 [0.0276, 0.0299] |
| scGen | 0.157 [0.142, 0.172] | 0.174 [0.160, 0.188] | 0.281 [0.268, 0.296] | 0.0335 [0.0319, 0.0353] |
| CPA | 0.014 [0.008, 0.020] | 0.015 [0.010, 0.021] | 0.231 [0.216, 0.246] | 0.0374 [0.0351, 0.0401] |
| State | 0.107 [0.089, 0.126] | 0.144 [0.126, 0.162] | 0.288 [0.270, 0.306] | 0.0372 [0.0360, 0.0384] |
| Drug mean (reference) | 0.129 [0.118, 0.141] | 0.143 [0.132, 0.155] | 0.296 [0.283, 0.310] | 0.0342 [0.0326, 0.0360] |

**Table S62: Every model of Table S6 with its replicate runs**, the baselines plate DMSO only and line-embedding ridge, and the superseded iVAE-based variants V0–V3 (development validation, before the seal; means over drugs). Other exploratory runs scored on the same rows are not listed (our model with drug-knowledge views and their label-shuffled controls, a second Kronecker hyper-parameter cap, variants of the bridges). $^{*}r_{\mathrm{within}}$: the Pearson-delta $r_w$ of $\mathrm{gap}_w$ (Sec. Ext. 5), the correlation over genes of the predicted shift $\hat{\Delta}_r$ with $Y_r - W_u$, where $W_u$ is the unit's DMSO reading (the mean over its DMSO wells, not a same-well control); it shares the noise of $W_u$ with the target and so is inflated. Top-50: $r_w$ on the 50 genes of the row with the largest observed $|Y_r - W_u|$. Plate DMSO only predicts no drug shift ($\hat{\Delta}_r = 0$), so its correlation scores ($r_{\mathrm{within}}$, $\mathrm{gap}_w$, top-50) are undefined (–). Kronecker, drug part: it omits the line and plate terms, which $r_{\mathrm{line}}$, gap and MSE also score, so these cells are not comparable with the other rows (Table S6). the first scGen run is the run of Table S6, the second a new training of the same configuration on a GPU; the CPU and GPU runs of our model are the same configuration trained on either device. Source: ledger imports[L].

| Model | $r^{*}_{\mathrm{within}}$ | $\mathrm{gap}_w$ | $r_{\mathrm{line}}$ | gap | MSE | top-50$^{*}$ |
| --- | --- | --- | --- | --- | --- | --- |
| Plate DMSO only | – | – | 0.233 | 0.001 | 0.0372 | – |
| Drug mean | 0.206 | 0.127 | 0.298 | 0.071 | 0.0341 | 0.407 |
| Two-way additive | 0.331 | 0.091 | 0.378 | 0.064 | 0.0316 | 0.540 |
| Line-embedding ridge | 0.338 | 0.102 | 0.383 | 0.073 | 0.0312 | 0.547 |
| Linear proximal bridge | 0.341 | 0.091 | 0.378 | 0.065 | 0.0313 | 0.547 |
| Kronecker, full | 0.369 | 0.093 | 0.385 | 0.066 | 0.0302 | 0.564 |
| Kronecker, drug part | 0.212 | 0.148 | 0.298 | 0.072 | 0.0335 | 0.379 |
| CPA | 0.020 | 0.013 | 0.235 | 0.004 | 0.0372 | 0.041 |
| scGen (run 1) | 0.241 | 0.153 | 0.284 | 0.052 | 0.0335 | 0.357 |
| scGen (run 2) | 0.244 | 0.155 | 0.284 | 0.052 | 0.0334 | 0.362 |
| State | 0.168 | 0.108 | 0.290 | 0.086 | 0.0369 | 0.249 |
| Early variant V0 (iVAE, pooled start) | 0.098 | 0.075 | 0.272 | 0.084 | 0.0346 | 0.216 |
| Early variant V1 (iVAE, same-plate start) | 0.210 | 0.083 | 0.284 | 0.062 | 0.0378 | 0.409 |
| Early variant V2 (+ bridge moment) | 0.198 | 0.072 | 0.281 | 0.056 | 0.0378 | 0.392 |
| Early variant V3 (+ far field, virial) | 0.153 | 0.065 | 0.276 | 0.044 | 0.0369 | 0.325 |
| Our model V4 (CPU run) | 0.391 | 0.118 | 0.399 | 0.090 | 0.0293 | 0.586 |
| Our model V4 (GPU run) | 0.391 | 0.118 | 0.399 | 0.090 | 0.0292 | 0.586 |
| Our model V5 (CPU run) | 0.393 | 0.121 | 0.400 | 0.091 | 0.0292 | 0.587 |
| Our model V5 (GPU run) | 0.393 | 0.120 | 0.399 | 0.092 | 0.0293 | 0.587 |

**Table S63: Ablations of our model** (same rows and scorer as Table S6; CPU runs, one seed each; run codes as in Table S49). V4_skel: the linear skeleton fitted on the run's training rows outside its checkpoint hold-out and scored alone ($f_\theta = 0$: no network, no simulation). Energy: distance between predicted and observed cells in the 50-dimensional basis (lower is better); for reference, the unit's DMSO cells shifted by nothing, by the drug mean and by this skeleton score 0.701, 0.425 and 0.348. –: V4_skel predicts a mean shift and simulates no cells, so it has no energy of its own; its shifted DMSO cells are the last reference value. GPU reruns of the 6 trained variants on the same rows (Table S62 shows those of V4 and V5) differ from these CPU runs by at most 0.0031 in $r_{\mathrm{line}}$, 0.0017 in $\mathrm{gap}_w$ and 0.00004 in MSE. Source: ledger imports[L].

| Variant | $r_{\mathrm{line}}$ ↑ | gap↑ | MSE↓ | $\mathrm{gap}_w$ ↑ | energy↓ |
|---|---|---|---|---|---|
| skeleton only ($f_\theta = 0$; V4_skel) | 0.377 | 0.065 | 0.0314 | 0.090 | – |
| no skeleton ($s_r = 0$; V4_noskel) | 0.298 | 0.061 | 0.0323 | 0.098 | 0.206 |
| no $\mathcal{L}_T$, $\mathcal{L}_0$, $\mathcal{L}_c$ (V4_nobc) | 0.377 | 0.065 | 0.0314 | 0.090 | 0.348 |
| mean pooling instead of set transformer (V4_mean) | 0.399 | 0.090 | 0.0292 | 0.116 | 0.112 |
| no kernel proximal moment $\mathcal{L}_m$ (V4_nokmom) | 0.400 | 0.093 | 0.0292 | 0.120 | 0.103 |
| V4 (all terms) | 0.399 | 0.090 | 0.0293 | 0.118 | 0.117 |
| V5 = V4 + measured signature $a_d$ | 0.400 | 0.091 | 0.0292 | 0.121 | 0.113 |

**External benchmarks.** Table S65 lists the benchmarks of pre-registration Addenda W and W3 and their status; Table S64 gives the pre-registered decisions of Sec. Ext. 6.6.

**Table S64: Pre-registered external decisions** (own files and splits; test rows scored once): ours minus the registered reference on the primary metric, 95% bootstrap intervals (no decision labels; the decisions and their outcomes are in Table S77). The registered W2/W3 rules compare against *both* references. Per-set scores: Tables S66–S68. scGen column: scGen minus the perturbation mean on W1, registered and run on W1 only (scGen's own benchmark); –: no scGen decision on W2 or W3. Proximal Kronecker (ours) is the name of the registered runs; it is a kernel ridge over contexts on W1, a Kronecker ridge over genes and lines on W2 and a kernel ridge over target genes on W3, with no plate correction on any of them (these benchmarks have no plates; Tables S66–S68). The perturbation mean also differs by benchmark (same captions). Tables S64–S68: ledger imports[L] (external environments).

| Benchmark | unit ($n$) | primary | reference | Proximal Kronecker (ours) | Our model (V5-ext) | scGen |
|---|---|---|---|---|---|---|
| W1: scGen / CPA sets | fold (27) | $r$ | pert. mean | $+0.034$ [+0.021, +0.049] | $-0.008$ [-0.017, +0.001] | $-0.073$ [-0.109, -0.038] |
| W2: Replogle–Nadig | gene (1708) | $\mathrm{gap}_w$ | pert. mean | $-0.054$ [-0.060, -0.047] | $-0.015$ [-0.021, -0.009] | – |
| | | | two-way | $-0.035$ [-0.038, -0.032] | $+0.003$ [+0.001, +0.006] | – |
| W3: GEARS, unseen singles | gene (2063) | $\mathrm{gap}_w$ | pert. mean | $+0.164$ [+0.157, +0.172] | $+0.164$ [+0.157, +0.172] | – |
| | | | linear | $+0.156$ [+0.149, +0.164] | $+0.156$ [+0.149, +0.164] | – |
| W3: Norman pairs | pair (128) | $r$ | additive | $-0.0171$ [-0.0331, -0.0001] | $-0.0172$ [-0.0332, -0.0001] | – |
| | | | pert. mean | $+0.194$ [+0.156, +0.231] | $+0.194$ [+0.156, +0.231] | – |

**Table S65: External benchmarks** and their status at the time of writing. Source: ledger imports[L] of the external summaries (App. X).

| Benchmark | Task (paper's own files and split) | Primary metric | Status |
|---|---|---|---|
| W1: scGen / CPA sets [Kang et al., 2018, Haber et al., 2017, Hagai et al., 2018] | leave one cell type / species out, one perturbation per set | Pearson-delta | all models scored (Table S66) |
| W2: Replogle–Nadig, State's files [Replogle et al., 2022, Adduri et al., 2026] | leave one cell line out, few-shot | $\mathrm{gap}_w$ | all models scored (Table S67) |
| W3: GEARS sets [Norman et al., 2019, Adamson et al., 2016, Dixit et al., 2016, Replogle et al., 2022] | unseen single genes; Norman gene pairs (0/1/2 seen); GEARS simulation split | $\mathrm{gap}_w$ (singles), Pearson-delta (pairs) | baselines and Kronecker scored (Table S68); V5-ext scored |

**Table S66: W1: context transfer on the scGen and CPA benchmarks** (Pearson-delta $r$ over all genes, mean over held-out contexts; each paper's own files). The decision unit is the fold; A5 uses the Kang cells with CPA's preprocessing and is reported separately. CPA 0.8.8 was added post hoc (2026-11-15) with its tutorial settings, early-stopped on a hold-out of training cells (Gaussian loss on the log-normalised files; stopping counted from the end of its adversarial warm-up, a rule set from the training logs before any scoring, since with the tutorial's own rule most folds kept a state from before the adversary was trained, which scored lower); descriptive, in no decision. Pooled over the 27 folds of the W1 decision, CPA minus the perturbation mean is $-0.087$ $[-0.140, -0.042]$ on $r$ (paired bootstrap over folds; post hoc, descriptive). Perturbation mean: the perturbation's mean shift over the training contexts. Proximal Kronecker (ours), the name of the registered run: on W1 a kernel ridge over contexts (one perturbation per set) with kernel $J + I + b_1 K_c$, $K_c$ the cosine similarity of the contexts' control means after removing their average, and $\lambda$, $b_1$ chosen by leave-one-training-context-out Pearson-delta; there is no plate and no plate correction. Shuffled context (control): the same model with the held-out context's control mean replaced in $K_c$ by that of a random other context, same hyper-parameters. Split-half ceiling: $\sqrt{2\rho/(1+\rho)}$, with $\rho$ the mean correlation over genes between the shifts computed from random halves of the perturbed and control cells (Spearman–Brown), the Pearson-delta a perfect prediction reaches under cell sampling noise. Source: ledger imports[L] (external environment; App. X).

| Model | Kang PBMC, IFN-$\beta$<br>7 folds | Haber, *H. polygyrus*<br>8 folds | Haber, *Salmonella*<br>8 folds | Hagai, LPS (species)<br>4 folds | Kang (CPA files)<br>8 folds |
| --- | --- | --- | --- | --- | --- |
| Perturbation mean (reference) | 0.872 | 0.785 | 0.782 | 0.590 | 0.855 |
| Proximal Kronecker (ours) | 0.953 | 0.803 | 0.802 | 0.598 | 0.921 |
| shuffled context (control) | 0.826 | 0.765 | 0.757 | 0.492 | 0.758 |
| Our model (V5-ext) | 0.866 | 0.785 | 0.763 | 0.583 | 0.856 |
| scGen 2.1.0 | 0.815 | 0.740 | 0.693 | 0.465 | 0.880 |
| CPA 0.8.8 (post hoc) | 0.826 | 0.648 | 0.675 | 0.567 | 0.751 |
| split-half ceiling of $r$ | 0.994 | 0.930 | 0.918 | 1.000 | 0.986 |

**Table S67: W2: Replogle–Nadig few-shot cell-line transfer** (State's files and folds; held-out lines; means over target genes). State 0.11.1 was added post hoc (2026-11-15), descriptive, in no decision: trained from scratch on each fold with the Tahoe-bench settings (`state_sm`, 20,000 steps, batch 16, lr $10^{-4}$, cell sets of 64; basal mapping random), its checkpoint chosen by validation loss on the inner hold-out genes, never on test genes. Its validation loss was still falling at the last step on every fold but Jurkat, so the same model was trained again for 80,000 steps (same data, split, settings and checkpoint rule; validation every 1,000 steps). The reason for this rerun was the first run's validation loss; both runs are shown. In the longer run the validation loss reached its lowest value before the end, and then rose, on every fold but RPE1, where it was lowest at the last step. Context mean: the mean shift of the held-out line's training genes, the same prediction for every test gene of that line (so $\text{gap}_w = 0$ by construction). Perturbation mean: the gene's mean shift over the other lines (the context mean when the gene is measured in no other line). Gene labels shuffled (control): the perturbation mean with the gene labels permuted among the fold's test genes. Proximal Kronecker (ours), the name of the registered run: on W2 a Kronecker kernel ridge over (gene, line) with $K_{\text{gene}} = J + g_0 I$ and $K_{\text{line}} = J + I + b_1 K_l$ ($K_l$ the cosine similarity of the lines' centred control means), $\lambda$, $g_0$, $b_1$ chosen by $\text{gap}_w$ on the inner hold-out rows; drug part: its prediction without the line main effect; no plate correction. Top-50 $r$: Pearson-delta on the 50 genes with the largest observed $|\text{shift}|$ of the test key. Discrimination: per test key, $1 - k/(N-1)$, with $k$ the number of the fold's other test keys whose observed shift is closer (L1 distance) to the prediction than the key's own and $N$ the fold's test keys (1: its own shift is the nearest; $\frac{1}{2}$: chance). Source: ledger import[L] (external environment; App. X).

| Model | $\text{gap}_w$ ↑ (primary) | Pearson-delta $r$ ↑ | top-50 $r$ ↑ | MSE↓ | discrimination↑ |
| --- | --- | --- | --- | --- | --- |
| Context mean | 0.000 | 0.384 | 0.494 | 0.0086 | 0.500 |
| Perturbation mean (reference) | 0.212 | 0.346 | 0.567 | 0.0107 | 0.700 |
| gene labels shuffled (control) | -0.001 | 0.133 | 0.213 | 0.0163 | 0.499 |
| Two-way additive (reference) | 0.193 | 0.410 | 0.621 | 0.0088 | 0.741 |
| Proximal Kronecker, full (ours) | 0.159 | 0.434 | 0.635 | 0.0073 | 0.658 |
| Proximal Kronecker, drug part (ours) | 0.259 | 0.221 | 0.407 | 0.0102 | 0.582 |
| Our model (V5-ext) | 0.197 | 0.422 | 0.628 | 0.0081 | 0.751 |
| State 0.11.1, 20,000 steps (post hoc) | 0.093 | 0.312 | 0.439 | 0.0085 | 0.643 |
| State 0.11.1, 80,000 steps (post hoc) | 0.144 | 0.395 | 0.508 | 0.0072 | 0.686 |

**Table S68: W3: GEARS benchmarks** (GEARS’ simulation split; means over test keys). *Not in the pooled decision (Dixit: too few test genes; Norman singles: the pair task is primary). Perturbation mean: the mean shift of all training single-gene perturbations (pairs: of all training pairs), since the test genes are unseen. Linear (Ahlmann-Eltze et al.): shift $= b + GWP^\top$, with $G$ the top 10 principal directions of the centred training single-gene shift matrix (readout genes), $P$ the rows of $G$ at the target genes, $W$ by ridge regression on both sides (penalty 0.1) and $b$ the mean training shift; pairs: $f(a) + f(b)$, $f$ the observed training single shift or else the linear prediction. Additive: the sum of the observed training single shifts of the pair’s genes (the mean single shift for a gene without one). Proximal Kronecker (ours), the name of the registered run: on W3 a kernel ridge over target genes with kernel $J + g_0 I + b_2 K_{\mathrm{GO}} + b_3 K_{\mathrm{resp}}$ ($K_{\mathrm{GO}}$: Jaccard similarity of GEARS’ gene-ontology sets; $K_{\mathrm{resp}}$: cosine similarity of the target genes’ readout columns of the training shift matrix), pairs $f(a) + f(b)$ plus a ridge interaction term, hyper-parameters chosen by mean $\mathrm{gap}_w$ on GEARS’ validation conditions; no plate correction. Gene views shuffled (control): the same hyper-parameters with $K_{\mathrm{GO}}$ and $K_{\mathrm{resp}}$ computed after permuting the gene labels. GEARS itself was not run (its package was not installed in our environment), and the simulation split is our re-implementation of GEARS’ split code, not checked against the package. Source: ledger imports[L] (external environment; App. X).

| *Unseen single genes: $gap_w$ / Pearson-delta $r$* | | | | | |
|---|---|---|---|---|---|
| Model | Adamson | Replogle K562 | Replogle RPE1 | Dixit* | Norman singles* |
| Perturbation mean (reference) | -0.000 / 0.748 | 0.003 / 0.379 | -0.001 / 0.620 | 0.000 / -0.013 | 0.002 / 0.487 |
| Linear (Ahlmann-Eltze et al.; reference) | 0.011 / 0.756 | 0.018 / 0.390 | 0.002 / 0.621 | 0.012 / -0.002 | 0.015 / 0.489 |
| Proximal Kronecker (ours) | 0.071 / 0.770 | 0.282 / 0.539 | 0.087 / 0.647 | 0.424 / 0.463 | 0.094 / 0.450 |
| gene views shuffled (control) | -0.011 / 0.699 | 0.006 / 0.295 | -0.001 / 0.578 | 0.005 / 0.119 | -0.002 / 0.412 |
| Our model (V5-ext) | 0.069 / 0.724 | 0.282 / 0.539 | 0.087 / 0.647 | 0.513 / 0.537 | 0.094 / 0.450 |
| *Norman gene pairs: Pearson-delta $r$ (primary) / $gap_w$, all pairs and by GEARS subgroup* | | | | | |
| Model | all pairs | 0 seen | 1 seen | 2 seen | |
| Additive (reference) | 0.754 / 0.350 | 0.577 / 0.021 | 0.724 / 0.310 | 0.903 / 0.580 | |
| Perturbation mean (reference) | 0.547 / 0.002 | 0.563 / 0.007 | 0.538 / -0.008 | 0.570 / 0.027 | |
| Linear | 0.756 / 0.354 | 0.574 / 0.020 | 0.727 / 0.316 | 0.903 / 0.580 | |
| Proximal Kronecker (ours) | 0.744 / 0.388 | 0.523 / 0.101 | 0.712 / 0.350 | 0.914 / 0.596 | |
| gene views shuffled (control) | 0.742 / 0.362 | 0.531 / 0.022 | 0.709 / 0.323 | 0.911 / 0.593 | |
| Our model (V5-ext) | 0.744 / 0.388 | 0.523 / 0.101 | 0.712 / 0.350 | 0.914 / 0.596 | |

**Figures.** Fig. S10 plots the main comparison; Fig. S11 the linear pilot and the held-out compound (Sec. Ext. 6.1).

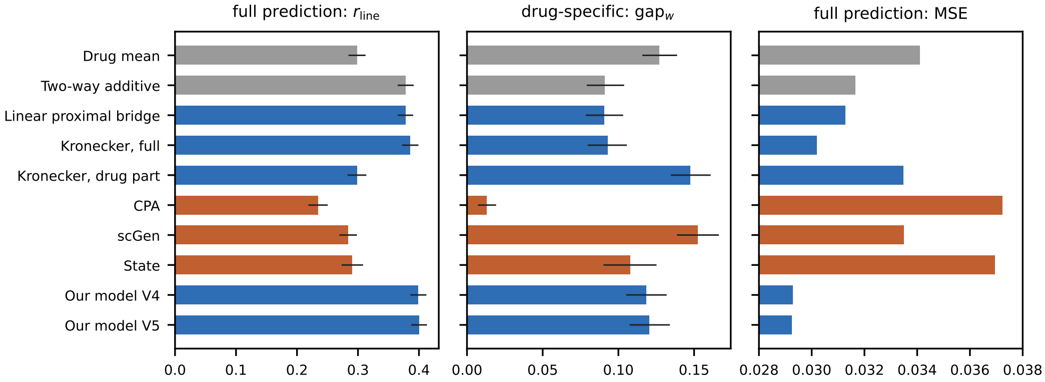


**Figure S10: Full prediction ($r_{\mathrm{line}}$, MSE) and drug-specific component ($\mathrm{gap}_w$)** on the 1,751 development-validation Tahoe rows (not the sealed test; these rows also served model selection before the seal), the same rows as the main paper’s Fig. 5, with MSE added. Linear proximal bridge: the linear skeleton of the main paper; our model V4: our model without the drug signature (App. W.1). Blue: ours; orange: published; grey: simple baselines. Lines are 95% drug-bootstrap intervals. Source: ledger imports[L].

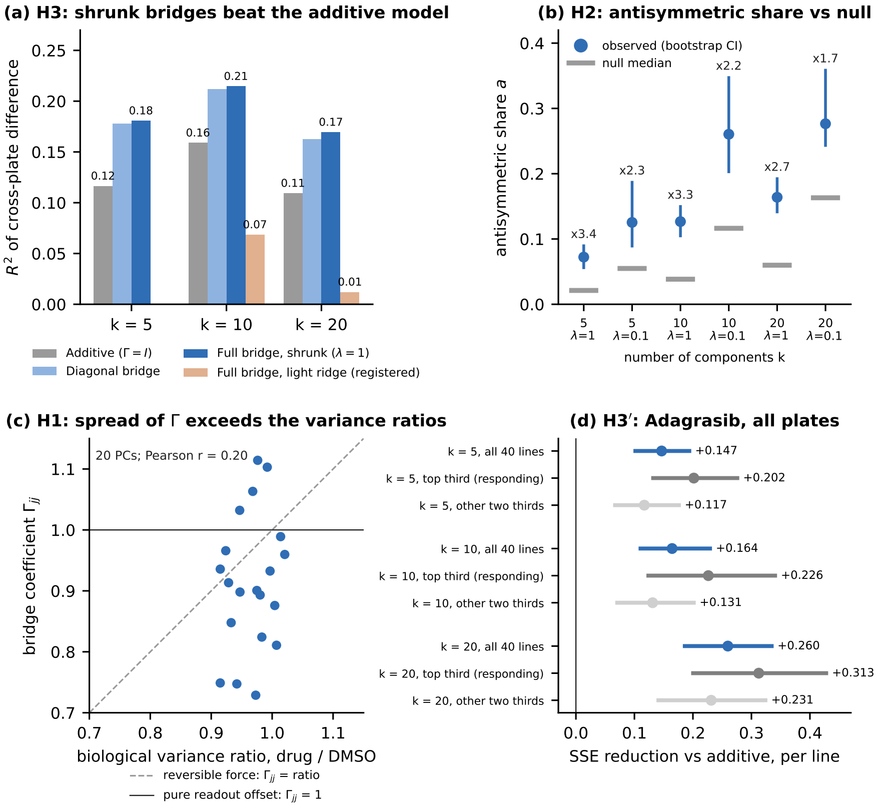


**Figure S11: Linear pilot and the held-out compound.** (a) H3: $R^2$ of the predicted difference between a drug's wells on two plates (56 drugs left out of the fit); shrunk bridges have a lower error than the additive model, the registered light-ridge bridge overfits. (b) H2: antisymmetric share against its bootstrap null. (c) H1: diagonal bridge coefficients spread far wider than the drug/DMSO variance ratios. (d) H3$'$: Adagrasib held out of every fit on all plates; per-line squared-error reduction of the registered bridge in the seal-safe rerun (40 training lines; App. V). 95% cluster-bootstrap intervals. Sources: (a)–(c) ledger imports[L] of the linear pilot and follow-up; (d) release group `adagrasib`.

**Earlier neural variants.** V0–V3 encoded cells with an identifiable VAE (negative-binomial decoder) and learned the drift from scratch; V1 started from same-plate DMSO cells, V2 added a bridge moment and V3 far-field and virial terms. In the common scorer V0–V3 all stay below the drug mean on $\mathrm{gap}_w$ (0.065–0.083) and on $r_{\mathrm{line}}$ (0.272–0.284; App. Table S62). Their registered comparisons (H4, H5) were made in the latent space of the run and are superseded; V4 replaced the decoder by the exact linear basis and the free drift by the skeleton plus correction (pre-registration Addendum D).

**Input and output of every stage.** Table S69 lists, for each stage of the predictor, what it reads, what it writes and on which rows it is fitted.

**Table S69: Input and output of every stage** of the predictor. Fitted on: the rows each stage is fitted on; —: scoring fits nothing.

| Stage | Input | Output | Fitted on |
| --- | --- | --- | --- |
| Measurement layer | UMI counts; plate, well, drug, dose, line | $Y_r, W_u, B_l \in \mathbb{R}^G$; $Z_r$ | training rows for $Z$ |
| Basis $Q$ | line-centred training shifts; training DMSO cells | $Q \in \mathbb{R}^{G \times 50}$ | training |
| Skeleton | $Y, W, Z$ in bridge coordinates | $\delta_r, s_r$ | fit rows |
| SDE | all DMSO cells of the unit; $c_r$; $\mathrm{ctx}_u$ | simulated end points | fit rows |
| Scoring | $\hat{Y}_r = W_u + \hat{\Delta}_r$, $Y_r$, other drugs' $Y_j$ | $\mathrm{gap}_w$, $r_{\mathrm{line}}$, gap, MSE, energy | — |

### T Noise Terms, Reference Processes and Cloud Shape of the Predictor

This section asks how much the unseen-drug result (main paper, Sec. 5.4; App. A.6; Sec. Ext. 6.7) depends on the noise of Eq. (S7), and whether the model does as well when its reference process is a Langevin system. It is exploratory and post hoc: the variants were run after the results of Sec. Ext. 6.7 were known, on the same leave-drug-group-out folds, training seeds and evaluation rows (training rows of the held-out drug groups); no validation or test row was read or scored. Only the reference process of the model changes (its drift, its noise, the bridge it is trained on and the metric that pairs cells); the network, the skeleton, the other losses, the step counts and the comparator runs are those of the V5k arm (App. P). Later subsections add learned noise terms (App. T.1), the value of the noise term on time data (App. T.2) and the check of cloud shape that the main paper cites (App. T.3).

**The main model is not a Langevin dynamics.** In Eq. (S7) the drift $b_t(\zeta) = s_r + f(\zeta, t)$ is a network of the state and of model time, and the noise term $G_t = \sigma(1 - t)$, which multiplies $\mathrm{d}B_t$, has a fixed scale $\sigma$ (App. P) times a factor $1 - t$ that decays to zero at the read-out $t = 1$. Overdamped Langevin dynamics, $\mathrm{d}X_t = -M\nabla U(X_t)\,\mathrm{d}t + (2M)^{1/2}\,\mathrm{d}B_t$ with a potential $U$ and a constant mobility $M$, has a time-independent gradient drift and a constant noise; it is reversible and relaxes to the Gibbs law $\propto e^{-U}$. Eq. (S7) has none of these properties: $f$ is not constrained to be a gradient and depends on $t$, and the noise vanishes at the end, so the process has no stationary law. It is a stochastic transport map over a unit interval of model time, from the unit's DMSO cells at $t = 0$ to the row's treated cells at $t = 1$, not a physical relaxation (Tahoe has a single read-out time). The noise spreads the cells along the path and is off at the read-out, so the last increments do not blur the predicted cloud; the training bridge has a constant $\sigma$ and only the simulator anneals (App. P).

**An Ornstein–Uhlenbeck (OU) reference.** The variant keeps the network and replaces the Brownian reference by an OU process whose stationary law is a Gaussian fitted to the unit's DMSO cloud (the unit's mean, a pooled covariance):

$$\mathrm{d}\zeta_t = \big[ -\theta(\zeta_t - \mu_u) + \rho_\theta\, s_r + f(\zeta_t, t) \big]\, \mathrm{d}t + G\, \mathrm{d}B_t, \qquad G = \kappa\, C_0^{1/2}, \quad \theta = \kappa^2/2, \tag{S26}$$

with $\mu_u$ the mean latent state of the unit's training DMSO cells and $C_0$ the within-unit covariance of the training DMSO cells, pooled over units and shrunk toward a scaled identity (here $\theta$ is the OU rate, not the network parameters of $f_\theta$; the gain $\rho_\theta$ is unrelated to the simulated cells $\rho_1^\theta$ and to the scalars $\hat{\rho}$; $\kappa$ is unrelated to the loss weights $\kappa_k$ and the scalar $\hat{\kappa}$). The gain $\rho_\theta = \theta/(1 - e^{-\theta})$ keeps the meaning of the skeleton: with $f = 0$ the mean still moves by $s_r$ over the unit interval. With $f = 0$ and $s_r = 0$ the law $N(\mu_u, C_0)$ is stationary, since $-\theta C_0 - C_0\theta + GG^\top = 0$ (fluctuation–dissipation). This reference is exactly an overdamped Langevin system: with $U(\zeta) = \frac{1}{2}(\zeta - \mu_u)^\top C_0^{-1}(\zeta - \mu_u)$ and $M = \frac{\kappa^2}{2}\, C_0$, $-M\nabla U(\zeta) = -\theta(\zeta - \mu_u)$ and $(2M)^{1/2} = G$. The OU variant is therefore a Langevin dynamics around the control state, pushed by the skeleton and corrected by the network. It is trained on the closed-form OU bridge (its draws, and its drift as the bridge-matching target), pairs DMSO and treated cells by optimal transport in the $C_0^{-1}$ metric, and simulates with the same constant noise, which does not vanish at the read-out. The noise scale $\kappa$ is not identified by the data: each row is observed only through its DMSO and treated clouds, and for every $\kappa$ a drift exists that carries the DMSO cloud into the treated cloud, so the marginals do not pin $\kappa$. It is a hyper-parameter. *Its result on Tahoe* (Table S70, readings below): with the OU reference the model still beats the shifted regression cloud at every $\kappa^2$ of the grid but the largest, but at no $\kappa^2$, the out-of-fold choice included, does it beat the single-step map or the static network, which the annealed noise does on the seed average, not in every seed (App. R); its ED is above the main model's at every $\kappa^2$ (no paired contrast between the main and the OU model was computed). Under the OU reference the dynamics thus add no detectable distributional gain over maps without dynamics, and the main model keeps its annealed noise.

**Scan and out-of-fold choice of $\kappa^2$.** Each value of $\kappa^2$ in Table S70 is a separate set of runs on every fold with both training seeds (`configs/sweeps/pth_ood_{ou,kappa,kappa_lo}.txt`); the low end of the grid was added after an interim look at the scan. The best row of a scan is optimistic, because its value is chosen on the scores it reports. The out-of-fold row removes this selection: for each fold, $\kappa^2$ minimises the drug-weighted mean ED of the model over the other folds (all evaluated drugs of those folds), and the fold is scored with that value, so the fold being scored never chooses its own $\kappa^2$ (criterion fixed before the scan finished). The annealed noise takes no part in the choice.

**Table S70: Reference-process variants of the predictor on unseen drugs** (Sec. Ext. 6.7; exploratory, post hoc; training rows of held-out drug groups; primary drug set; V5k arm, both training seeds). ED: energy distance between the model's simulated cells and the observed treated cells (per drug, then the mean over drugs; lower is better) with its 95% drug-bootstrap interval. Contrasts: model minus comparator in ED, mean and 95% paired drug-bootstrap interval; win: the interval lies below zero; worse: above zero; tie: it contains zero. Comparators (App. P): P1, the unit's DMSO cells shifted to the drug regression's mean; the single-step map (the same network with a single deterministic step); the static network (a perceptron with the same inputs that predicts the mean shift). The comparator runs are the same in every row; only the model's reference process changes. First row: the main model, Eq. (S7), as in Fig. S3; OU rows: Eq. (S26). Lower block (added after the runs finished; same folds, seeds and comparator runs): the learned noise terms of App. T.1, nd (Eq. (S27)) on the annealed noise of the main model or on the OU reference, lv (Eq. (S28), linked to the drift) and nl (the same noise with the OU drift); their paired contrasts with their fixed-noise comparators are in Table S73. $\kappa^2$: the noise scale of the OU reference (Eq. (S26)); –: not applicable, because the annealed noise $\sigma(1-t)$ has a fixed scale $\sigma$ and no $\kappa$.

| Noise | $\kappa^2$ | ED of the model (95% interval) | P1: model − shifted regression cloud | | model − single-step map | | model − static network | |
|---|---|---|---|---|---|---|---|---|
| $\sigma(1-t)$ (paper) | – | 0.487<br>[0.380, 0.609] | −0.0625<br>[−0.0799, −0.0442] | win | −0.0098<br>[−0.0173, −0.0030] | win | −0.0111<br>[−0.0208, −0.0015] | win |
| OU | 0.003 | 0.491<br>[0.384, 0.613] | −0.0584<br>[−0.0749, −0.0415] | win | −0.0032<br>[−0.0086, +0.0018] | tie | −0.0070<br>[−0.0162, +0.0019] | tie |
| OU | 0.01 | 0.490<br>[0.382, 0.611] | −0.0597<br>[−0.0758, −0.0427] | win | −0.0039<br>[−0.0094, +0.0016] | tie | −0.0083<br>[−0.0174, +0.0008] | tie |
| OU | 0.03 | 0.495<br>[0.386, 0.616] | −0.0549<br>[−0.0712, −0.0377] | win | −0.0002<br>[−0.0050, +0.0048] | tie | −0.0035<br>[−0.0127, +0.0055] | tie |
| OU | 0.1 | 0.497<br>[0.390, 0.619] | −0.0529<br>[−0.0694, −0.0351] | win | +0.0015<br>[−0.0054, +0.0077] | tie | −0.0015<br>[−0.0108, +0.0074] | tie |
| OU | 0.3 | 0.515<br>[0.407, 0.637] | −0.0346<br>[−0.0514, −0.0164] | win | +0.0207<br>[+0.0146, +0.0267] | worse | +0.0167<br>[+0.0086, +0.0248] | worse |
| OU | 1 | 0.573<br>[0.467, 0.693] | +0.0233<br>[+0.0054, +0.0427] | worse | +0.0796<br>[+0.0724, +0.0868] | worse | +0.0747<br>[+0.0655, +0.0836] | worse |
| OU, out of fold | 0.01† | 0.490<br>[0.382, 0.611] | −0.0597<br>[−0.0758, −0.0427] | win | −0.0039<br>[−0.0094, +0.0016] | tie | −0.0083<br>[−0.0174, +0.0008] | tie |
| *Learned noise terms (App. T.1; Table S73)* | | | | | | | | |
| nd, on $\sigma(1-t)$ | – | 0.491<br>[0.383, 0.612] | −0.0592<br>[−0.0747, −0.0426] | win | −0.0062<br>[−0.0123, −0.0007] | win | −0.0078<br>[−0.0171, +0.0014] | tie |
| nd, on OU | 0.01 | 0.494<br>[0.385, 0.617] | −0.0561<br>[−0.0735, −0.0367] | win | −0.0017<br>[−0.0075, +0.0042] | tie | −0.0047<br>[−0.0138, +0.0050] | tie |
| lv (linked) | 0.01 | 0.494<br>[0.386, 0.616] | −0.0557<br>[−0.0721, −0.0385] | win | 0.0000<br>[−0.0049, +0.0052] | tie | −0.0043<br>[−0.0128, +0.0046] | tie |
| nl (not linked) | 0.01 | 0.491<br>[0.384, 0.612] | −0.0588<br>[−0.0760, −0.0408] | win | −0.0031<br>[−0.0088, +0.0023] | tie | −0.0074<br>[−0.0160, +0.0018] | tie |
| lv (linked) | 0.1 | 0.495<br>[0.387, 0.616] | −0.0551<br>[−0.0718, −0.0376] | win | −0.0004<br>[−0.0059, +0.0052] | tie | −0.0037<br>[−0.0118, +0.0047] | tie |
| Drugs (primary set) | | 291 | | | | | | |

† chosen for each fold on the other folds; the same value in every fold, so this row repeats the runs of that value.

**Reading (exploratory, post hoc).** (i) The main model, with its annealed noise term, has the lowest ED of all variants in Table S70, the learned noise terms included, and it is the only variant whose gains over both the single-step map and the static network are wins. The intervals of the ED levels overlap, as they include the spread between drugs, and no paired contrast between variants was computed; the decisive columns are the paired contrasts against the comparator runs that all rows share. (ii) Every OU reference but that with the largest $\kappa^2$ beats the shifted regression cloud (P1), like the main model. As $\kappa^2$ shrinks, the OU model approaches the main model in every column, down to the out-of-fold choice; the smallest value of the grid is no better. The out-of-fold choice ties the single-step map and the static network. At the large end of the grid the OU model is worse than both, and at the largest value also worse than the shifted cloud. (iii) Is the SDE needed? An SDE with a network drift and an annealed noise that is not OU (the main model) beats every comparator of the table (training seeds 1–2; over 4 seeds its gains over the single-step map and the static network hold only on the seed average, App. R); with a Langevin (OU) reference and the same network the SDE

**Table S71: Leak check of the reference-process variants.** Verdicts of the contrasts of Table S70 on the drug sets of Fig. S6: all evaluated drugs (all); without the cross-fold near-twin drugs (prim., the primary set of Table S70); and also without drugs that have a close seen analogue (sens.). A near twin or a close analogue of a held-out drug in a training fold could carry its response into the fold's model; a verdict that changed when such drugs are removed would point to a leak. Lower block: the learned noise terms of Table S70. $\kappa^2$ and –: as in Table S70.

| | | P1: shifted cloud | | | single-step map | | | static network | | |
|---|---|---|---|---|---|---|---|---|---|---|
| Noise | $\kappa^2$ | all | prim. | sens. | all | prim. | sens. | all | prim. | sens. |
| $\sigma(1-t)$ (paper) | – | win | win | win | win | win | win | win | win | win |
| OU | 0.003 | win | win | win | tie | tie | tie | tie | tie | tie |
| OU | 0.01 | win | win | win | tie | tie | tie | tie | tie | tie |
| OU | 0.03 | win | win | win | tie | tie | tie | tie | tie | tie |
| OU | 0.1 | win | win | win | tie | tie | tie | tie | tie | tie |
| OU | 0.3 | win | win | win | worse | worse | worse | worse | worse | worse |
| OU | 1 | worse | worse | worse | worse | worse | worse | worse | worse | worse |
| OU, out of fold | $0.01^\dagger$ | win | win | win | tie | tie | tie | tie | tie | tie |
| *Learned noise terms* | | | | | | | | | | |
| nd, on $\sigma(1-t)$ | – | win | win | win | **tie** | **win** | **win** | tie | tie | tie |
| nd, on OU | 0.01 | win | win | win | tie | tie | tie | tie | tie | tie |
| lv (linked) | 0.01 | win | win | win | tie | tie | tie | tie | tie | tie |
| nl (not linked) | 0.01 | win | win | win | tie | tie | tie | tie | tie | tie |
| lv (linked) | 0.1 | win | win | win | tie | tie | tie | tie | tie | tie |
| Drugs in the set | | 302 | 291 | 283 | 302 | 291 | 283 | 302 | 291 | 283 |

Verdicts that differ between the drug sets are set in bold; $^\dagger$ out-of-fold choice, as in Table S70.

still beats the shifted cloud, but its dynamics add no detectable distributional gain over the single-step map or the static network at any $\kappa^2$ of the grid. The variants differ in several parts at once (reference drift, noise shape and schedule, training bridge, pairing metric), so this comparison does not isolate which part carries the gain. The table leaves out the model with a drug-free offset of the unit in its skeleton, which beats the main model (Sec. Ext. 6.7; App. A.6). So the main model's dynamics add a distributional gain over maps without dynamics on the seed average, but no drug-specific skill beyond the kernel-ridge skeleton (main paper, Sec. 5.4). (iv) Learned noise terms $G$ (a noise network, and a $G$ linked to the drift through a potential, which changes the drift with it) are in App. T.1; their Tahoe runs are the lower block of Table S70, and their planned contrasts are in Table S73. No learned noise improves on its fixed-noise comparator: the noise network on the annealed noise ties the main model ($+0.0033$ $[-0.0004, +0.0072]$), the noise network on the OU reference is worse than that reference ($+0.0036$ $[+0.0002, +0.0075]$), and the linked and unlinked Langevin noises tie the OU reference. Every learned noise beats the shifted regression cloud; only the noise network on the annealed noise also beats the single-step map ($-0.0062$ $[-0.0123, -0.0007]$), and none beats the static network. With a single read-out time such a noise is not identified, for the same reason as $\kappa$, and would have to be regularised or chosen out of fold like $\kappa^2$ (earlier time-course runs that fitted noise scales are not reported in this paper; Table S22). (v) Leak check (Table S71): no verdict of the reference-process variants differs between all evaluated drugs, the primary set and the sensitivity set, so their ranking does not rest on drugs that have a near twin or a close analogue in a training fold. Of the learned noise terms, one verdict differs: the win of the noise network on the annealed noise over the single-step map holds on the primary and sensitivity sets and is a tie on all evaluated drugs, so that win depends on the drug set.

#### T.1 Learned noise: an unlinked noise network and a drift-linked (Langevin) noise (exploratory, post hoc)

The noise of the main model is a fixed annealed schedule (Eq. (S7)), and that of the OU reference a fixed constant (Eq. (S26)). At the authors' request we also tried noises that are learned together with the drift. This subsection is exploratory and post hoc: a written design fixed the arms, comparators and contrasts before the runs, after the results of Sec. Ext. 6.7 were known, and no other result of the paper uses these noises. Each arm changes only the reference process of a comparator run; the drift network, the skeleton, the losses, the step counts, the checkpoint rule and the training seed are the comparator's.

**Noise network without a link (arm nd).** The noise of the OU reference is multiplied, coordinate by coordinate, by a learned positive factor:

$$\mathrm{d}\zeta_t = \big[-\theta(\zeta_t-\mu_u)+\rho_\theta\, s+f(\zeta_t,t)\big]\,\mathrm{d}t+G\,\mathrm{diag}\big(e^{h_\phi(x_t)}\big)\,\mathrm{d}B_t, \quad h_\phi = \log 3\, \tanh\big(g_\phi(x_t)/\log 3\big), \tag{S27}$$

with $\theta$, $\mu_u$, $\rho_\theta$ and $G = \kappa C_0^{1/2}$ as in Eq. (S26), $s$ the skeleton push of the unit and $f$ the comparator's drift network. The input $x_t$ holds the state relative to the unit mean, model time and the unit mean, each coordinate in units of the DMSO standard deviation; $g_\phi$ is a small multilayer perceptron whose last layer starts at zero, so that a run starts as its comparator, and a penalty on $h_\phi^2$ keeps $e^{h_\phi}$ close to 1. The factor lies in $[\frac{1}{3}, 3]$: this arm is a bounded, state-dependent modulation of the OU reference's noise term, not an unrestricted noise network, and nothing ties it to the drift. (On the annealed base of the main model the same factor multiplies $\sigma(1-t)$, so the noise still vanishes at the read-out; that arm was run on the Tahoe unseen-drug folds, where the input of $g_\phi$ is the state, model time and the row's condition; see below.)

**Noise linked to the drift (arms lv, lvk; arm nl without the link).** In whitened coordinates $w = C_0^{-1/2}(\zeta - \mu_u)$, with $\theta = \kappa^2/2$, the reference is an overdamped Langevin dynamics with a potential $\Phi$ and a state-dependent diagonal mobility $D$:

$$\mathrm{d}w_t = \big[-D(w_t)\nabla\Phi(w_t) + \nabla\!\cdot\! D(w_t)\big]\,\mathrm{d}t + \big(2D(w_t)\big)^{1/2}\mathrm{d}B_t, \qquad D(w) = \theta\,\mathrm{diag}\big(e^{d_g+d(w)}\big), \tag{S28}$$

where $(\nabla\!\cdot\! D)_k = \theta\, e^{d_g+d_k(w)}\,\delta_k(w)$, $\delta_k = \partial d_k/\partial w_k$, is the exact Itô divergence term. In the state coordinates the reference drift and noise are

$$b(\zeta) = -\theta\, C_0^{1/2}\Big[e^{d_g+d(w)} \odot \big(\nabla\Phi(w) - \delta(w)\big)\Big], \qquad G(\zeta) = \kappa\, C_0^{1/2}\,\mathrm{diag}\big(e^{(d_g+d(w))/2}\big),$$

and the predictor is $\mathrm{d}\zeta_t = [b(\zeta_t)+\rho_\theta s+f(\zeta_t,t)]\,\mathrm{d}t+G(\zeta_t)\,\mathrm{d}B_t$. The potential $\Phi(w) = \frac{1}{2}\sum_k \lambda_k w_k^2 + \sum_j a_j \log\cosh(u_j^\top w + c_j)$ is fitted to the training DMSO cells by score matching [Hyvärinen, 2005] and then frozen; pre-registered rules replace it by a quadratic potential when the fit does not beat the Gaussian on held-out DMSO cells, in the score-matching loss or as the target of a Langevin sampler. The mobility exponent $d(w) = \log 4\, \tanh(g_\psi(w)/\log 4)$, with $g_\psi$ a network with one hidden layer that is zero at the start and centred at the DMSO cells, lets the noise amplitude vary by a factor within $[\frac{1}{2}, 2]$; penalties on $d^2$ and on its Jacobian keep it smooth. The scalar $d_g$ is zero in arm lv; arm lvk learns it, that is a time scale $\hat{\kappa}^2 = \kappa^2 e^{d_g}$ whose upper end is set by the Euler step. *Why link them.* With no drug ($s = 0$, $f = 0$) the stationary probability current of Eq. (S28), $J = -D\nabla p - p\,D\nabla\Phi$, vanishes for $p \propto e^{-\Phi}$ whatever the positive diagonal $D$ (fluctuation–dissipation). The untreated state $\propto e^{-\Phi(C_0^{-1/2}(\zeta-\mu_u))}$ therefore stays stationary whatever noise is learned, and more noise in a direction comes with a stronger pull back along it. The OU reference is the case $\Phi = \frac{1}{2}|w|^2$, $d = 0$, $d_g = 0$, where $b = -\theta(\zeta - \mu_u)$ and $G = \kappa C_0^{1/2}$. Arm nl keeps the OU drift $-\theta(\zeta - \mu_u)$ with the learned $G(\zeta)$, so its untreated law is not held fixed. The stationary law belongs to the reference: it is exact when the drug-off drift is zero (the push family below) and otherwise only encouraged by the loss that keeps DMSO cells in place, as for the OU reference; $\Phi$ is pooled over units, not each unit's law. The noise parameters ($\phi$; $\psi$ and $d_g$) are trained with the drift by the comparator's simulation losses, and their initialisation is shared by every training seed, so the seeds vary the drift initialisation and the batches: agreement of sign over seeds is weak evidence for the noise part.

**Data, comparators and scores.** A noise can be judged only where cells are observed at several times. On the MIX-Seq trametinib time course (Table S21) each run fits every time but the held-out one, 12 h (interpolation) or 48 h (the last time, extrapolation), and simulates each line's treated cells at that time from the line's DMSO cells; model time runs from DMSO ($t = 0$) to the last time ($t = 1$), and the unit is the line. The *network family* (`mlp_shared`) has the skeleton push $s$ of the line (a least-squares slope of its mean displacement over time) with a learned correction, and an autonomous state-dependent network $f(\zeta)$: it is the family closest to the paper's model. The *push family* has the same push and no network ($f = 0$): a control without any state-dependent drift, not a candidate model. Every comparator is the same family with the OU reference of Eq. (S26) at $\kappa^2 = 0.1$ (per

**Table S72: Learned noises on the MIX-Seq time course** (App. T.1; exploratory, post hoc). Each row: a learned noise minus the comparator with the OU reference (same drift family, 3 training seeds); lower is better. $\Delta$relED: mean over seeds; seeds: the sign of each seed's difference; $\Delta$line ED: mean over the 22 lines with its 95% line-bootstrap interval, and relative to the comparator's mean line ED; $\Delta$spread: difference of the spread ratio (above zero: a wider simulated cloud); win: interval below zero and every seed negative; worse: interval above zero and every seed positive (0 contrasts); tie: otherwise. The comparator's relED heads each block. Arms: nd, noise network without a link (Eq. (S27)); lv, noise linked to the drift (Eq. (S28)); nl, the same noise with the OU drift (no link); lvk, lv with a learned time scale. Network family: skeleton push and an autonomous drift network, the family of the paper's model; push family: no state-dependent drift, a control. Leave-lines-out: the held-out lines at every time, a drift network conditioned on the line's DMSO cells, 5 folds $\times$ 2 seeds; seeds: signs over folds and seeds; $\Delta$spread: the difference of the spread ratio averaged over the observed times and over the (fold, seed) pairs (descriptive, post hoc); arms nl and lvk were not run leave-lines-out. Dashes: lvk at 48 h, no run, because its runs stopped before training at the step-size check of the Euler scheme (reading iv) and were not rerun, since the fix would change the frozen code of the paper; verdict of the leave-lines-out rows, not applicable, because the design fixed no decision rule for them.

| Arm | $\Delta$relED | seeds | $\Delta$line ED [95% interval] | rel. | $\Delta$spread | verdict |
| --- | --- | --- | --- | --- | --- | --- |
| *Network family, held-out 12 h* (comparator relED 0.132) | | | | | | |
| nd | +0.0054 | − − + | +0.0007 [−0.0002, +0.0018] | +4.1% | +0.027 | tie |
| lv | −0.0005 | − − + | −0.0001 [−0.0006, +0.0004] | −0.4% | −0.002 | tie |
| nl | +0.0018 | − + + | +0.0002 [−0.0002, +0.0007] | +1.4% | −0.002 | tie |
| lvk | −0.0035 | − − + | −0.0005 [−0.0013, +0.0004] | −2.6% | −0.004 | tie |
| *Network family, held-out 48 h* (comparator relED 0.458) | | | | | | |
| nd | −0.0369 | − − − | −0.0173 [−0.0300, −0.0064] | −8.1% | −0.059 | win |
| lv | −0.0085 | − − + | −0.0040 [−0.0113, +0.0040] | −1.9% | −0.010 | tie |
| nl | −0.0137 | − − − | −0.0064 [−0.0115, −0.0019] | −3.0% | +0.027 | win |
| lvk | – | – | – | – | – | – |
| *Push family (control), held-out 12 h* (comparator relED 0.436) | | | | | | |
| nd | −0.0148 | − − − | −0.0020 [−0.0036, −0.0004] | −3.4% | +0.066 | win |
| lv | −0.0114 | − − − | −0.0015 [−0.0026, −0.0005] | −2.6% | 0.000 | win |
| nl | −0.0027 | − − − | −0.0004 [−0.0010, +0.0003] | −0.6% | +0.008 | tie |
| lvk | −0.0419 | − − − | −0.0056 [−0.0084, −0.0028] | −9.6% | −0.004 | win |
| *Push family (control), held-out 48 h* (comparator relED 0.939) | | | | | | |
| nd | −0.0317 | − − − | −0.0148 [−0.0208, −0.0086] | −3.4% | +0.121 | win |
| lv | −0.0528 | − − − | −0.0247 [−0.0313, −0.0185] | −5.6% | +0.048 | win |
| nl | −0.0201 | − − − | −0.0094 [−0.0123, −0.0064] | −2.1% | +0.126 | win |
| lvk | – | – | – | – | – | – |
| *Leave-lines-out, all times* (comparator relED 0.699) | | | | | | |
| nd | −0.0095 | mixed | −0.0025 [−0.0071, +0.0018] | −2.9% | +0.006 | – |
| lv | −0.0268 | mixed | −0.0029 [−0.0054, −0.0004] | −3.3% | −0.020 | – |

unit of model time) and the same 3 training seeds. These are therefore not runs of the main model, and they say nothing about its annealed noise. Scores at the held-out time: relED, the energy distance between simulated and observed cells divided by that between the line's DMSO and observed cells, summed over lines (lower is better; 1: no closer than the DMSO cells), differenced seed by seed; the line ED, each line's energy distance (in units of the median DMSO distance) averaged over seeds and differenced line by line, with a line bootstrap of the mean difference (2,000 draws, 22 lines; the interval resamples lines, not seeds); and the spread ratio $\operatorname{tr}\operatorname{Cov}(\text{simulated})/\operatorname{tr}\operatorname{Cov}(\text{observed})$. A contrast is a win when the line interval lies below zero and every seed has a lower relED, as in the plan's rule for Tahoe (the plan fixed no decision rule for MIX-Seq). The held-out times are not a one-look test: many runs of the time-course grid have scored them (Table S21).

**Reading (exploratory, post hoc).** (i) *Network family.* In the family of the paper's model (comparator relED 0.132 at 12 h and 0.458 at 48 h) no learned noise differs from the OU reference at 12 h: every arm ties, with seeds of both signs. At 48 h the noise network ($-0.0369$ in relED; line ED $-0.0173$ $[-0.0300, -0.0064]$) and the unlinked Langevin noise ($-0.0137$; $-0.0064$ $[-0.0115, -0.0019]$) win, every seed lower, and the linked Langevin noise ties ($-0.0085$). (ii) *Push family (control).* Without a state-dependent drift the model is far less accurate (comparator relED 0.436 and 0.939, against 0.132 and 0.458 in the network family). There nearly every learned noise wins at both times (6 of 7 contrasts, every seed lower; the unlinked Langevin noise ties at 12 h), most for the linked arms (lv $-0.0528$ at 48 h, lvk $-0.0419$ at 12 h). We read this as the noise standing in for the missing state-dependent drift, not as a better model of the cells' noise: the noise network widens the cloud (spread ratio $+0.066$ and $+0.121$), which lowers ED when the mean is off (App. T.3), and the fitted potential is far from quadratic (a bound on its curvature of 42 and 52 at the 12 h and 48 h holds, against 1 for the OU reference), which also slows the push in the stiffest direction (by a factor 0.43 and 0.36), so the linked arms change the mean path as well as the noise. Of the 8 wins of Table S72, 8 survive Holm's adjustment of the line-bootstrap $p$-values over its 14 held-out-time contrasts at the family-wise level that matches the 95% intervals. (iii) *Leave-lines-out* (Table S22(a); comparator relED 0.699 over all times): the linked Langevin noise lowers the line ED a little ($-0.0029$ $[-0.0054, -0.0004]$, $-3.3\%$ of the comparator's), but the signs of its relED differences over folds and seeds are mixed, so it is not a win under the rule above, and its potential fell back to the quadratic in 3 of the 5 folds; the noise network ties ($-0.0025$ $[-0.0071, +0.0018]$). (iv) *Learned time scale.* Arm lvk has no run at 48 h: its runs stopped before training at the step-size check of the Euler scheme. At 12 h its $\hat{\kappa}^2$ is 0.254 in the network family and 0.275 in the push family, where it lies at the upper end of its range (0.285, set by the Euler step) in all seeds: a bounded value and a diagnostic, not an estimate of the cells' time scale.

**Tahoe unseen-drug folds (exploratory, post hoc).** The written design also fixed learned-noise arms on the unseen-drug folds of Sec. Ext. 6.7, with 10 runs per arm (every fold, both training seeds), each with the network, skeleton, losses, steps and checkpoint rule of its comparator: nd on the annealed noise of the main model, against the main model; nd on the OU reference; and lv and nl, each against the OU reference with the same $\kappa^2$ (Table S73). The plan's rule, fixed before the runs: a contrast is a win (worse) when its 95% paired drug-bootstrap interval lies below (above) zero, both seeds agree in sign and, for its first family of contrasts, Holm's adjusted $p$ is below the level that matches the intervals. In every run of the linked arms (20 of 20) the fitted potential was replaced by the quadratic under the pre-registered sampler rule, so on Tahoe the linked arm is the OU drift with a learned state-dependent mobility and its divergence term. *Reading.* No learned noise improves on its comparator. The noise network ties the main model ($+0.0033$ $[-0.0004, +0.0072]$) and is worse than the OU reference when placed on it ($+0.0036$ $[+0.0002, +0.0075]$). The linked noise lies above the OU reference at the smaller $\kappa^2$ ($+0.0040$ $[+0.0004, +0.0077]$), but its Holm-adjusted $p$ is 0.152, so it is a tie under the rule; it ties the OU reference at the larger $\kappa^2$, and the link (lv − nl) and the unlinked noise (nl − OU) tie. Against the shared comparators (lower block of Table S70) every learned noise beats the shifted regression cloud, only the noise network on the annealed noise beats the single-step map ($-0.0062$ $[-0.0123, -0.0007]$, a win that depends on the drug set, Table S71), and none beats the static network (the noise network on the annealed noise: $-0.0078$ $[-0.0171, +0.0014]$). A run of the main model repeated with the code of these arms was bitwise identical to the stored run.

**What this does not show.** A lower energy distance at a held-out time shows that a learned noise predicts that time better, not that $h_\phi$, $d$ or $\hat{\kappa}^2$ is the noise of the cells. With a flexible drift the laws of the cells at the observed times do not determine the diffusion (the argument given for $\kappa$ above), so these arms are predictive variants with diagnostics, not identified noise. Several read-out times can at most pin the time scale $\theta$, and only under the linked form with a time-constant push; on MIX-Seq even that is bounded by the step size (reading iv). With a single read-out time, as on Tahoe, not even the time scale is identified. *Tahoe.* There the learned noises add no gain over their fixed-noise comparators (paragraph above), and every other Tahoe result of the paper uses the annealed noise of Eq. (S7). *Code check.* A comparator run repeated with the code of these arms reproduced its 92 final scores bit for bit.

#### T.2 Value of $G$ on coupled time data (sci-fate; exploratory, post hoc)

On Tahoe and on the MIX-Seq time course the cells of one time are not linked to those of another, so with a flexible drift the noise term $G$ is not identified (App. T.1). sci-fate [Cao et al., 2020] labels newly made RNA during a window of $\tau = 2\,\mathrm{h}$ before each harvest; with first-order decay at a per-gene rate fitted at the untreated steady state, a cell's old RNA gives its state $\hat{z}$ one window earlier, so each cell carries an observed transition $\Delta z = z - \hat{z}$, and a transition variance, hence $G$, can be scored. We use the A549 dexamethasone time course (7,404 cells after quality control, 1,450 genes, a principal-component basis of the fit-time cells). The fit times are 0, 2, 4 and 8 h; 6 h (interpolation) and 10 h (extrapolation) are held out from the decay rates, the basis, the technical null, the translation

**Table S73: Learned noises on the Tahoe unseen drugs: planned contrasts** (App. T.1; exploratory, post hoc; training rows of held-out drug groups; primary drug set; 10 runs per arm and per comparator). $\Delta$ED: the learned-noise arm minus its fixed-noise comparator, mean over drugs with its 95% paired drug-bootstrap interval (runs paired by fold and seed, seeds averaged per drug); lower is better. Seeds: the sign of the difference for each training seed. Mean part: the same contrast for the control cloud moved to each model's predicted mean; shape part: the rest (total minus mean part). Upper block: the noise network nd (Eq. (S27)) on the annealed noise of the main model and on the OU reference; lower block: the linked (lv, Eq. (S28)) and unlinked (nl) Langevin noises. $\kappa^2$: of the OU reference of both arms of a row; –: not applicable, because the annealed noise has no $\kappa$. Holm $p$: Holm's adjustment over the plan's first family of contrasts (the rows with a value); –: not in that family, because the plan added these contrasts without an adjustment. Verdict: the plan's rule (text).

| | | $\Delta$ED | | of which | | | |
|---|---|---|---|---|---|---|---|
| Contrast | $\kappa^2$ | (95% interval) | seeds | mean part | shape part | Holm $p$ | verdict |
| nd on $\sigma(1-t) - \sigma(1-t)$ (main model) | – | $+0.0033$ $[-0.0004, +0.0072]$ | $+/+$ | $+0.0031$ $[-0.0006, +0.0071]$ | $+0.0001$ $[-0.0002, +0.0004]$ | 0.172 | tie |
| nd on OU $-$ OU | 0.01 | $+0.0036$ $[+0.0002, +0.0075]$ | $+/+$ | $+0.0027$ $[-0.0009, +0.0067]$ | $+0.0009$ $[+0.0005, +0.0012]$ | – | worse |
| lv $-$ OU | 0.01 | $+0.0040$ $[+0.0004, +0.0077]$ | $+/+$ | $+0.0033$ $[-0.0002, +0.0068]$ | $+0.0007$ $[+0.0005, +0.0010]$ | 0.152 | tie |
| lv $-$ nl | 0.01 | $+0.0031$ $[0.0000, +0.0061]$ | $+/+$ | $+0.0029$ $[-0.0001, +0.0058]$ | $+0.0002$ $[0.0000, +0.0005]$ | 0.162 | tie |
| nl $-$ OU | 0.01 | $+0.0009$ $[-0.0018, +0.0036]$ | $+/+$ | $+0.0004$ $[-0.0022, +0.0030]$ | $+0.0005$ $[+0.0003, +0.0007]$ | 0.495 | tie |
| lv $-$ OU | 0.1 | $-0.0022$ $[-0.0062, +0.0017]$ | $-/-$ | $-0.0014$ $[-0.0053, +0.0024]$ | $-0.0008$ $[-0.0012, -0.0004]$ | – | tie |
| Drugs (primary set) | | 291 | | | | | |

and training. The transition model is one Euler step,

$$\Delta z \sim N\big(b + \tau\,[s(h, d) + f'(\hat{z}, t, d)],\ R + \tau\,\mathrm{diag}(G^2)\big),$$

with $R$ and $b$ the technical look-back error of a thinning null (no dynamics), $s$ a translation per fit time, $f'$ a drift network of the same form in every arm below (its own contrasts are not results of this paper), and $d = 1$ while dexamethasone is present, which is confounded with time (the first time is the only untreated one). Arm names carry the prefix sf- to keep them apart from the decisions F1–F4 and G1–G2 of Addenda E1.f and E1.g. The arms differ in the diagonal, positive $G$ and in whether a random effect $b_p$ of the PCR well (a technical unit crossed with time) enters: sf-F1, a constant $G = e^{a}$; sf-G1, $G = e^{a_d}$, a function of the drug state alone; sf-G2, $G = e^{a_d + \log 3\, \tanh g_\phi(\hat{z}, d)}$, a function of the cell state and the drug ($g_\phi$ a small network); sf-F2, sf-F1 with $b_p$ as an input of the drift network $f'$; sf-G0b, sf-F2 with $b_p$ also in $\log G$; sf-G1b and sf-G2b, sf-G1 and sf-G2 with $b_p$ both in $f'$ and in $G$ (code `lines/time_sde/tsde/scifate.py`; an earlier version of this appendix described sf-G1b as sf-G1 with $b_p$ in $\log G$ only). So sf-G1 $-$ sf-F1, sf-G2 $-$ sf-G1, sf-G0b $-$ sf-F2 and sf-G2b $-$ sf-G1b change only $G$, while sf-G1b $-$ sf-G1, the contrast the design registered for a PCR-well effect in $G$, changes the drift too. Scores per cell at the held-out times: the Gaussian transition negative log-likelihood per dimension (NLL, nats) and the squared error of the transition mean (MSE). Contrasts are arm minus arm over the cells of 3 training seeds, with 95% intervals from a bootstrap over RT-well clusters (62 and 64 clusters at the held-out times; Table S74).

**Reading.** A $G$ of the cell state and the drug lowers the held-out NLL at both times (sf-G2 $-$ sf-G1 $-0.0305$ $[-0.0346, -0.0267]$ and $-0.0382$ $[-0.0418, -0.0350]$; with the PCR-well effect, sf-G2b $-$ sf-G1b $-0.0184$ $[-0.0222, -0.0149]$ and $-0.0194$ $[-0.0234, -0.0160]$), and a $G$ of the drug state alone changes nothing (sf-G1 $-$ sf-F1 $0.0000$ $[-0.0001, 0.0000]$). At the interpolated time neither changes the mean error (sf-G2 $-$ sf-G1 $-0.034$ $[-0.162, +0.090]$; sf-G1 $-$ sf-F1 $0.000$ $[-0.001, 0.000]$), but at the extrapolated time a $G$ of the cell state lowers it (sf-G2 $-$ sf-G1 $-0.520$ $[-0.627, -0.409]$; post hoc). $G$ reaches the predicted mean only through the drift, which is fitted with the same likelihood, so a $G$ that reweights cells can move the fitted drift (our reading, untested). On these data $G$ thus shapes mainly the predicted uncertainty, and at the later time also the fitted mean. A PCR-well effect in $G$ alone lowers the NLL and the mean error at both times (sf-G0b $-$ sf-F2 $-0.0157$ $[-0.0179, -0.0136]$ and $-0.0173$ $[-0.0190, -0.0157]$; MSE $-0.278$ $[-0.350, -0.210]$ and $-0.243$ $[-0.302, -0.180]$; post hoc). The registered contrast sf-G1b

**Table S74: Value of $G$ on sci-fate** (App. T.2; exploratory, post hoc). Arms: the form of the noise term $G$ and where the PCR-well effect $b_p$ enters (text); NLL: Gaussian transition negative log-likelihood per dimension (nats); MSE: squared error of the transition mean; at the held-out times; means over cells and 3 training seeds. Contrasts: arm minus arm (lower is better) with 95% RT-well cluster-bootstrap intervals. The 10 h MSE column, the rows sf-F2, sf-G0b and sf-G2b, and the contrasts marked $^{\ddagger}$ were computed later from the stored per-cell scores with the report's own contrast code, after it had reproduced every stored contrast and level exactly (post hoc, descriptive; `scripts/r22/noise_posthoc.py`).

| Arm ($G$ a function of; where $b_p$ enters) | NLL, 6 h | NLL, 10 h | MSE, 6 h | MSE, 10 h |
|---|---|---|---|---|
| sf-F1 (constant) | 1.3139 | 1.3140 | 18.254 | 18.584 |
| sf-G1 (drug state) | 1.3139 | 1.3140 | 18.254 | 18.584 |
| sf-G2 (cell state and drug state) | 1.2833 | 1.2758 | 18.220 | 18.064 |
| sf-F2 (constant; $b_p$ in $f'$) | 1.3203 | 1.3161 | 18.627 | 18.627 |
| sf-G0b (constant; $b_p$ in $f'$ and $G$) | 1.3045 | 1.2988 | 18.349 | 18.384 |
| sf-G1b (drug state; $b_p$ in $f'$ and $G$) | 1.3044 | 1.2987 | 18.348 | 18.384 |
| sf-G2b (cell and drug state; $b_p$ in $f'$ and $G$) | 1.2860 | 1.2793 | 18.388 | 18.236 |
| *Only $G$ changes* | | | | |
| sf-G1 − sf-F1 | 0.0000 [−0.0001, 0.0000] | 0.0000 [0.0000, 0.0000] | 0.000 [−0.001, 0.000] | 0.000 [−0.001, 0.000] |
| sf-G2 − sf-G1 | −0.0305 [−0.0346, −0.0267] | −0.0382 [−0.0418, −0.0350] | −0.034 [−0.162, +0.090] | −0.520 [−0.627, −0.409] |
| sf-G0b − sf-F2$^{\ddagger}$ | −0.0157 [−0.0179, −0.0136] | −0.0173 [−0.0190, −0.0157] | −0.278 [−0.350, −0.210] | −0.243 [−0.302, −0.180] |
| sf-G2b − sf-G1b$^{\ddagger}$ | −0.0184 [−0.0222, −0.0149] | −0.0194 [−0.0234, −0.0160] | +0.040 [−0.081, +0.155] | −0.149 [−0.255, −0.041] |
| *$G$ and drift change (registered PCR-well contrast)* | | | | |
| sf-G1b − sf-G1 | −0.0094 [−0.0120, −0.0068] | −0.0152 [−0.0177, −0.0128] | +0.094 [−0.001, +0.193] | −0.200 [−0.297, −0.098] |

− sf-G1 ($-0.0094$ $[-0.0120, -0.0068]$ and $-0.0152$ $[-0.0177, -0.0128]$) adds the effect to the drift and to $G$ at once, so it does not isolate $G$. *Caveats.* 3 training seeds, one drug and one line; the look-back state rests on a decay model fitted at the untreated time, and the drug state is confounded with time, so a $G$ of the drug state means a $G$ during exposure against the untreated steady state. This is a one-step transition model, not the SDE of Eq. (S7): it shows that $G$ can be identified where transitions are observed, not the $G$ of the Tahoe predictor. A learned $G$ conditioned on the row was trained on the Tahoe unseen-drug folds (arm nd on the annealed noise, App. T.1); it ties the main model ($+0.0033$ $[-0.0004, +0.0072]$).

#### T.3 A shape-beyond-translation trap (exploratory, post hoc)

Does the network part of the drift change the shape of the predicted cloud of cells, beyond moving the control cloud to a new mean? A series of exploratory analyses asked this after the results of Sec. Ext. 6.7 were known. They use the same leave-drug-group-out folds and the training rows of the held-out drugs, and score with energy distance (ED; lower is better). A written design fixed the rules of each analysis before its scores were computed, and no validation or test row was read. Their numbers are copied from the stored result files of these analyses, not printed by the macro pipeline. *Headroom.* A DMSO well translated to the true treated mean leaves an ED above the DMSO-versus-DMSO floor; this is the part of the treated-versus-DMSO discrepancy that no translation removes. On Tahoe it is 2.39% [2.13%, 2.62%] of the whole discrepancy (one-well ED: one DMSO well against the treated well, with the finite-sample bias of the mean-matched floor removed by Richardson extrapolation; uncorrected, the ratio reads 1.90%). ED in the model's latent space, with the cells of a single well, has little power to detect shape differences, so this share bounds what ED can credit to shape, not the biological size of shape changes. *The trap.* At the predicted mean of a Kronecker skeleton (the primary skeleton of these analyses, not the kernel-ridge skeleton of the dynamics model: the Kronecker model of Sec. Ext. 4 refitted on each unseen-drug fold, whose drug kernel adds, with the same weight as the chemistry, target-occupancy and mechanism views, a signed gene-graph view of the drug's targets, the view built for the external benchmark W3), explicit shape maps lower ED (Table S75). These maps change the shape of the unit's DMSO cloud but keep its mean (the time-one flow of a linear network term). A drug-agnostic spread, which uses no drug information, does as well as a drug-informed shape map. At the true mean the same maps raise ED. Scored at the true mean, one shape does lower ED: the line's drug-agnostic treated shape ($-0.0073$ $[-0.0079, -0.0067]$ against translation), the same for every drug. The gains of the drug-informed maps therefore behave like variance inflation that hedges the error of the predicted mean, not like shape: a wider cloud is closer, in ED, to a target whose location is uncertain. A posterior-predictive cloud, the line's shape widened by the cross-fitted covariance of the mean error, makes this hedge explicit; at the predicted mean it beats the line shape, the drug-agnostic spread and an isotropic widening of the same trace (a drug-specific width adds no resolved gain), and it loses at the true mean. The cloud part of Fig. S3(b) is of this kind: it compares the model's cells with the control cloud moved to the model's own predicted mean, so, like the gains above, it can reflect a hedge of the mean error rather than a learned shape. *Lesson.* Score a predicted shape at the true mean; at a predicted mean, ED rewards spread that covers the error of the mean.

**Table S75: Shape gains at the predicted and at the true mean** (exploratory, post hoc; unseen-drug folds, training rows of the held-out drugs). Paired differences in ED (two-well reference, all of the unit's DMSO cells), mean and 95% paired drug-bootstrap interval; $< 0$: the first cloud is closer to the observed treated cells. *Predicted mean*: every cloud is centred at the skeleton's predicted mean; *true mean*: at the observed treated mean. Rows: the training rows of the held-out drugs with enough treated cells and enough cells in each DMSO well. Translation: the control cloud moved to the mean, unchanged in shape. Line shape: one treated shape per line, from the seen drugs' treated cells of that line (no drug information). Drug-informed shape map: a kernel-ridge map of treated shape from similar seen drugs. Drug-agnostic spread: the mean shape map over all rows of the fold's seen drugs, pooled over lines, the same for every held-out drug. Posterior-predictive cloud: the line shape widened by the cross-fitted covariance of the mean error. Isotropic widening: the line shape widened equally in every direction to the same trace. Skeleton: the Kronecker skeleton of the text (Kronecker model with a signed gene-graph view of the targets). The upper block comes from an earlier analysis round and the lower block from a later round on the same rows (13,355 rows, 291 drugs), which refits the drug-agnostic spread. The true-mean value of the drug-informed minus drug-agnostic row was computed afterwards from the stored per-row scores with that round's own bootstrap (post hoc; `scripts/r22/noise_posthoc.py`); the line-shape row and the drug-agnostic and isotropic rows of the lower block are copied from the stored result file of the later round. –: not computed, because the later round stored its true-mean contrasts only against translation and the line shape.

| Comparison | predicted mean | true mean |
| --- | --- | --- |
| drug-informed shape map − translation | $-0.00343$ $[-0.00439, -0.00253]$ | $+0.00795$ $[+0.00717, +0.00880]$ |
| drug-agnostic spread − translation | $-0.00336$ $[-0.00430, -0.00247]$ | $+0.00794$ $[+0.00716, +0.00879]$ |
| drug-informed − drug-agnostic | $-0.00008$ $[-0.00021, +0.00006]$ | $0.00000$ $[-0.00017, +0.00019]$ |
| line shape − translation | $-0.00048$ $[-0.00096, +0.00005]$ | $-0.00728$ $[-0.00793, -0.00667]$ |
| posterior-predictive cloud − line shape | $-0.00791$ $[-0.00949, -0.00639]$ | $+0.0078$ $[+0.0067, +0.0090]$ |
| posterior-predictive cloud − drug-agnostic spread | $-0.00493$ $[-0.00543, -0.00445]$ | – |
| posterior-predictive cloud − isotropic widening | $-0.00090$ $[-0.00120, -0.00061]$ | – |

### U Pre-registration Summary

What was registered, when, and with what outcome? This appendix answers for every claim of the main paper, whose Sec. 4 defines the tiers; App. V gives the protocol of each addendum.

**Look ledger.** Table S76 lists, for each sealed set, how it was sealed and held, which technical controls guarded it, every look at it with its date and registration, and the leaks we found. It is built from the dated entries of the pre-registration file, the seal record and its look log, and the split record; a look is any run that read the set's targets to score a model.

**Table S76: Look ledger of the sealed sets.** *Custody* is the same for every set: the seals were self-imposed, no one independent of the analysis held the sealed targets, and they stayed on the analysis account, under which the AI agent (GenAI disclosure of the main paper) also ran; that account could read them, so the seals rest on written rules and on the code controls listed, not on access rights. Registered: governed by an addendum written before the look (the addenda of the seal and of the looks of 2026-10-22 and 2026-10-23 record the authors' approval verbatim); post hoc: written after the results that motivated it. Counts are generated values. The primary analyses of the validation look and of the test look have the same number of rows, 1,601 and 1,601 (294 and 296 drugs): a coincidence, since the validation and test groups are disjoint sets of (drug, line) groups and each count is read from its own score file.

| Sealed set | Sealing and controls | Looks (date; registered or post hoc; rows; reruns) | Leaks found and fixed |
| --- | --- | --- | --- |
| Validation groups of the Tahoe split (1,751 scored rows, 302 drugs) | Sealed on 2026-10-21 by the authors' decision (Addendum V), after development use. At the seal: sha256 of the split, the bench files and the validation targets recorded, and these files made read-only. The common scorer refuses validation rows unless an addendum is named, and logs each opened run; scripts that print scores themselves are bound by the written rule only. Every release run blanks the targets of non-training rows on load. | 2026-10-19 to 2026-10-21, before the seal: development scoring of 74 distinct models and configurations, the baselines included (159 scorings in 24 score files; not a registered look; the seal record lists each scoring and is a ledger import, Table S82). 2026-10-19, before the seal (registered, Addendum A): the held-out-compound run scored, with the training lines, the Adagrasib rows of 5 validation lines (70 rows), as registered; the release rerun scores training lines only (App. V). 2026-10-23 (registered, Addendum VC): the one logged look after the seal, 1,601 rows of 294 drugs in the primary analysis and 280 validation plate pairs (56 drugs); no rerun. The rows had been used to design the model family before the seal, so this look tests only choices made after it (Table S60). | Salt twins (audit of 2026-10-21): some validation rows have a same-line salt twin in training; the look of 2026-10-23 leaves them out of its primary analysis. $\mathrm{gap}_w$ reference rows (found 2026-10-21, Addendum M.2): the reference term of training-row scores drew sealed validation rows (never the row's own target); now training rows only, and the Kronecker choice is unchanged (old-reference scores reproduced exactly) without them. |
| Test groups of the Tahoe split (1,747 scorable rows, 302 drugs) | Sealed from the first pre-registration (2026-10-19: scored once, after the configuration is frozen); never in a development bench. The test bench, built on 2026-10-22, hashed the targets without displaying them. The scorer runs only under Addendum T, once, with a lock, hashed outputs and a logged opening and closing; a rerun only for a logged code bug. The benches of all plates store no expression of the test groups. | 2026-10-22, before the look: a short code-path check in test mode wrote test predictions, which were archived and never scored (deviation record of Addendum T). 2026-10-22 (registered, Addendum T): the one scoring run; no rerun. 2026-10-22 (post hoc, Addendum T.post): contrasts of our model from the logged per-row scores of that run; no target re-read, no new look (App. Table S59). | Salt twins: the 146 scorable test rows with a same-line salt twin in training are left out of the primary analysis by the rule of Addendum T, written before the look; the secondary analysis keeps them. The reference rows of test-row scores exclude validation rows, so the look did not touch the validation seal. |
| Frozen held-out sets of an earlier project (drug groups; test samples) | Frozen by that project before this project's first pre-registration (2026-10-19). Removal only: asserted absent from every bench. | None: never loaded into a fit or a score. | Salt forms (audit of 2026-10-21): some frozen held-out drugs have their other salt form in training; recorded, not changed, since these sets are not scored. |

*Not sealed, but held out from development:* the 8 new plates of the fresh-plate test. Their training rows had entered the fits of the held-out-compound test (Addendum A, 2026-10-19), and Adagrasib supplies 85% of their pairs; the registration of the fresh-plate test (Addendum E1.f, 2026-10-22) was written after a metadata-only count, and its estimators were frozen on the development bench (App. V). Later analyses of the same pairs are reported with their tier (App. V).

**The pre-registration file.** It was written in steps, each before the data it governs were read. **Main** (H1–H5) and **Addendum A** ($\mathrm{H3}'$): split rules, the bridge tests and the iVAE variants. **B**: the comparison with published models. **D, D.1**: noisy control proxy, kernel bridge and neural V4 with the boundary losses; the diagnostic that demoted $r_{\mathrm{within}}$. **H**: V5. **I.1, I.2**: the Kronecker model (exploratory). **V**: the validation seal. **W, W.1, W.2, W3, W3.1**: the external benchmarks, written before any external model or baseline was run, and the logged deviations (scorer timing; the failed first GEARS run of V5-ext). **C2, B2**: the inner-split tests of dilution and of the Kronecker skeleton. **M.2, M.2b**: the $\mathrm{gap}_w$ reference-set audit and the re-selections (both reproduce the old hold-out scores exactly and keep their choices). **P** (with deviations P.d1–P.d6): NPS, V6, E1, E2, E5. **P.1, P.2**: unseen drugs. **T**: the one confirmatory test look. **P.3**: an exploratory, post-hoc optimiser follow-up of V6 (after P, outside every decision). **E1.k, E1.r, E1.t**: follow-ups of E1 (fitted scalar, reliability decomposition, identify-then-denoise), registered after E1's results and before their own runs, so post hoc in motivation; E1.t was amended before its code, after E1.r's post hoc well split. **P.4**: seeds 2–3 and the released unseen-drug folds. **T.post**: descriptive V5 contrasts from the logged look, no new look. **P.5**: exploratory training length, seed ensembles and blends. **E1.f, E1.g, I.3, P.6**

(2026-10-22): the fresh-plate test, fusion, the protein-language-model view and further exploratory runs. **E1.z, E1.n, E1.dr, P.8** (2026-10-23): the instrument check, nonlinear denoisers, the doubly robust correction and the denoised skeleton (App. V). **VC** (2026-10-23): the one logged look at the validation rows after the seal, approved by the authors and run once (Table S60; Table S76). **B1.1, B1.10** (2026-10-23): the replicate-plate and different-position tests, with an implementation amendment written before their results (decisions and outcomes: App. J.4). **Revision protocols** (from 2026-11-01, after the new-plate results had been read): R2.0 reads every plate-pair contrast with plates as clusters, by the leave-one-plate-out jackknife, so on Tahoe these readings are post hoc. R2.b registers the plate-clustered test of $\Gamma = I$ on the new plates before any test of it was computed there (App. L). **Second screen, Prospective, Prospective A1** (2026-11-14): the L1000 replication, the prospective test on further lines and its dated amendment (App. O). Deviations are logged in place; first scores are kept. Tables S77 and S79, with Tables S4 and S5 for the L1000 addenda, App. J.4 for B1.1 and B1.10 and App. L for R2.b, list every prediction behind this paper's claims with its outcome; "not supported" includes predictions that were too cautious.

**Table S77: Pre-registered predictions and outcomes.** Tahoe validation rows: development, before the seal. Inner split: development. W1–W3: external, test rows scored once. Intervals: paired 95% bootstrap. Predictions are quoted from the pre-registration; every outcome is a generated value (ledger imports[L] as in the cited tables). C2-T4: the registered prediction gave no operational definition of the "noise drop", so that half was never computed; no definition is added after the fact. E5: printed with one more decimal than elsewhere, because its values agree at the usual precision.

| ID | Prediction (decision rule) | Outcome |
|---|---|---|
| H3$'$ | bridge improves on the additive plate correction for a compound held out on all plates (per-line SSE gain, CI $> 0$) | **holds** (decision rule, CI $> 0$): $k = 10$: $+0.164$ $[+0.110, +0.229]$ (seal-safe rerun, 40 training lines; App. V); the size prediction (little gain or a loss on most lines) **not supported**, in the bridge's favour |
| H1/H2 | $\Gamma$ reflects a reversible plate force; zero antisymmetric part | **not supported**: H1 not supported; H2 mixed as registered (App. Fig. S11) |
| D3 | V4 $\geq$ linear bridge $-0.005$ on $\text{gap}_w$ | holds, too cautious: 0.118 vs 0.091 |
| H | V5 $-$ V4 on $\text{gap}_w$ in $[0, +0.010]$ | **holds**: 0.121 vs 0.118 |
| I.2 | Kronecker drug part matches scGen on $\text{gap}_w$ | **holds** (no clear difference; development summary before the seal[L]): $-0.0070$ $[-0.0143, +0.0002]$; levels 0.148 vs 0.155 |
| C2-T1 | $\lvert\epsilon\rvert < 0.01$ for every model; median $\pi$ of V5 below the drug mean's | **holds**: max $\lvert\bar{\epsilon}\rvert$ 0.0083; 0.56 vs 0.80 |
| C2-T2 | V5 $-$ drug mean on $\text{gap}_w(\hat{\delta})$: no clear difference in $[-0.01, +0.01]$ | **not supported** (in our favour): improvement $+0.041$ $[+0.036, +0.046]$ |
| C2-T3 | V5c $-$ V5 on $\text{gap}_w(\hat{\delta})$ in $[0, +0.010]$ | **holds**: $+0.0037$ $[+0.0016, +0.0057]$ |
| C2-T4 | centred replicate correlation not below raw by more than the noise drop; one graph component in most lines | partly untested: $-0.043$ $[-0.064, -0.022]$, noise drop not computed; **not supported**: 46 lines have 2 components and 4 lines have 3 components |
| B-T0 | EM vs direct posterior mean, relative error $< 10^{-3}$ | **holds**: $5 \times 10^{-8}$ |
| B-T1 | V5k $-$ Kronecker on $\text{gap}_w(\hat{\delta})$: no clear difference in $[-0.005, +0.010]$ | **not supported** (in our favour): improvement $+0.035$ $[+0.030, +0.039]$ |
| B-T2 | V5k $-$ V5 on $\text{gap}_w(\hat{\delta})$: improvement, $+0.01..+0.03$ | **not supported**: $-0.0050$ $[-0.0085, -0.0013]$ |
| B-T3 | V5k $-$ drug mean on $\text{gap}_w(\hat{p})$: no clear difference or improvement | **holds**: no clear difference $-0.0007$ $[-0.0059, +0.0049]$ |
| B-T4 | Kronecker $-$ skeleton on $\text{gap}_w(\hat{\delta})$: improvement | **not supported**: no clear difference $-0.0001$ $[-0.0047, +0.0046]$ |
| W1 | Kronecker $-$ pert. mean $+0.01..+0.03$ $r$; V5-ext matches; scGen $\leq$ pert. mean | **not supported** in our favour (above the range): $+0.034$ $[+0.021, +0.049]$; V5-ext matches (holds): $-0.008$ $[-0.017, +0.001]$; scGen $\leq$ pert. mean (holds): $-0.073$ $[-0.109, -0.038]$ |
| W2 | Kronecker $+0.005..+0.02$ $\text{gap}_w$ over two-way; V5-ext matches two-way | **not supported**: Kronecker $-0.035$ $[-0.038, -0.032]$; V5-ext $+0.0034$ $[+0.0006, +0.0063]$ but $-0.0155$ $[-0.0214, -0.0094]$ vs pert. mean |
| W3-S | linear $\text{gap}_w$ small, $> 0$; Kronecker $\geq$ linear by $0..+0.02$; shuffled gene views score lower | linear $+0.0079$ $[+0.0063, +0.0096]$ (holds, low end); Kronecker $+0.156$ $[+0.149, +0.164]$ (**not supported** in our favour); shuffled $+0.0014$ $[-0.0017, +0.0045]$ vs pert. mean (holds) |
| W3-P | Kronecker $\approx$ additive on 2-seen pairs, $>$ additive on 0/1-seen pairs | 2-seen holds; 0/1-seen **not supported** (Table S68); all pairs $-0.0171$ $[-0.0331, -0.0001]$ |
| W3 | V5-ext matches Kronecker | **holds**: pooled decisions match Kronecker's ($+0.164$ $[+0.157, +0.172]$ vs $+0.164$ $[+0.157, +0.172]$ against the pert. mean); per set they differ (Table S68) |
| E5 | Kronecker's gain over linear shrinks by $\geq$30% without self read-out | **not supported**: $+0.1562$ $[+0.1489, +0.1642]$ $\rightarrow$ $+0.1564$ $[+0.1490, +0.1644]$ |

**Table S78: Pre-registered predictions and outcomes (Table S77), continued.** Notes as in Table S77.

| ID | Prediction (decision rule) | Outcome |
| --- | --- | --- |
| P | NPS moment risk $<$ the linear prior bridge's (unit-held-out CV) | holds vs 2SLS (line): NPS $-$ 2SLS $-0.0060$ (sd 0.0070 over 5 unit folds); no clear difference vs 2SLS (line, component): $-0.0014$ (sd 0.0043) |
| E1 | DMSO clearly better than none; NPS $\leq$ linear prior; NPS $-$ DMSO in $[-0.05, 0]$; free $\Gamma$ farther from $I$ | **not supported** by the mean (relative error, DMSO $-$ none $+0.231$ [$+0.029$, $+0.456$]), holds by the median ($-0.034$); holds (NPS $-$ linear prior $-0.054$ [$-0.078$, $-0.031$]); **not supported** in our favour ($-0.285$ [$-0.370$, $-0.205$]); holds (by construction) |
| E2 | residual-plate correlation $> 0.1$ (Systema-centred); $\approx 0$ for $Y - W$ | **not supported** (both): residual-plate correlation from $-0.35$ (V5k) to $-0.43$ (zero prediction), the opposite sign; the $Y - W$ target itself correlates $-0.43$ with the plate |
| P (V6) | V6 $-$ V5 $\text{gap}_w$ between 0 and $+0.01$; V6 $-$ drug mean no clear difference; V6 $-$ V5 $\text{gap}_w(\hat{\delta})$ $0..+0.01$; energy V6 $\leq$ V5; $\text{V6}^*$ $-$ V6 in $[-0.005, 0]$; V6_lin $-$ V6 no clear difference; V6_nosep $-$ V6 no clear difference or deterioration | **not supported**: $-0.0181$ [$-0.0213$, $-0.0151$]; **not supported**: $-0.0217$ [$-0.0264$, $-0.0169$]; **not supported**: $-0.0182$ [$-0.0210$, $-0.0155$]; **not supported**: $+0.1508$ [$+0.1372$, $+0.1634$]; **not supported**: $+0.0063$ [$+0.0050$, $+0.0076$]; **not supported**: $-0.0015$ [$-0.0024$, $-0.0004$]; **holds**: $-0.0028$ [$-0.0044$, $-0.0010$] |
| P.1 | KRR $-$ zero drug $+0.02..+0.06$; kNN between zero drug and KRR; V6 $\approx$ KRR | **not supported** (size): $+0.0057$ [$+0.0026$, $+0.0091$]; **not supported** for $\text{gap}_w$ ($+0.0081$ [$+0.0042$, $+0.0126$]); **holds**: $+0.0006$ [$-0.0023$, $+0.0033$] |
| P.2 | Kronecker $-$ KRR $+0.005..+0.02$ | **holds**: $+0.0072$ [$+0.0046$, $+0.0101$] |
| T | $\text{V6}^*-$V5 between 0 and $+0.01$; $\text{V6}^*-$drug mean no clear difference; $r_{\text{line}}$ $+0.07..+0.11$; MSE lower | **not supported**: $-0.0163$ [$-0.0191$, $-0.0137$]; **not supported**: $-0.0228$ [$-0.0282$, $-0.0177$]; **holds**: $+0.089$ [$+0.085$, $+0.093$]; **holds**: $-0.0043$ [$-0.0049$, $-0.0038$] |
| P.3 | (exploratory) R1 $-$ $\text{V6}^*$ $> 0$; R1 $-$ V5 no clear difference; R2 $-$ R1 no clear difference or deterioration; R3 between $\text{V6}^*$ and R1; R4 $-$ V5 no clear difference | **not supported**: $-0.0006$ [$-0.0017$, $+0.0005$]; **not supported**: $-0.0125$ [$-0.0155$, $-0.0098$]; **holds**: R2 $-$ R1 $-0.0036$ [$-0.0044$, $-0.0029$]; **not supported**: R3 $-$ $\text{V6}^*$ $+0.0072$ [$+0.0059$, $+0.0086$] with R1 matched to $\text{V6}^*$; **not supported**: $+0.0021$ [$+0.0008$, $+0.0034$]; no prediction for R5, R6 (R3 $-$ R6 $+0.0071$ [$+0.0052$, $+0.0093$]) |

**Table S79: Pre-registered predictions and outcomes, continued:** the follow-up addenda written on 2026-10-22 and 2026-10-23 after the test look (all on training rows or the inner split; post hoc in motivation, each written before its run).

| ID | Prediction (decision rule) | Outcome |
|---|---|---|
| E1.k | (written after E1; post hoc in motivation) $\kappa$ (the error of $\hat{\kappa}\times$DMSO) in $[0.90, 1.00]$; NPS $-$ $\kappa$ no clear difference; fixed effects $-$ $\kappa < 0$ | **not supported** (better than predicted): 0.836 [0.727, 0.955]; **not supported**: $+0.110$ [$+0.076$, $+0.152$]; **holds** by drug: $-0.081$ [$-0.154$, $-0.003$] (reverses by unit pair) |
| E1.r | $\hat{R} \in [0.55, 0.85]$; $\hat{\rho} \in [0.70, 0.95]$; $\hat{\rho}\hat{R}$ within $\hat{\kappa} \pm 0.1$; $\hat{\rho}\hat{R}\times$DMSO $-$ $\kappa$ no clear difference; $\hat{R}\times$NPS $-$ NPS $< -0.05$; $\hat{R}\times$NPS $-$ $\kappa$ no clear difference; per-pair $R \leq$ pooled | **not supported**: 0.878–0.883; **holds**: 0.801–0.834; **not supported**: 0.705–0.732 vs 0.512–0.618; **not supported**: $+0.079$ [$+0.048$, $+0.114$]; **holds**: $-0.080$ [$-0.103$, $-0.059$]; **not supported**: $+0.031$ [$+0.011$, $+0.053$]; **not supported** (no power; per-pair $-$ pooled $+0.0005$ [$-0.0002$, $+0.0012$]) |
| E1.t | every denoiser improves on NPS by $\geq 0.05$; Wiener ($\hat{\rho}$) within 0.02 of $\hat{\rho}\hat{R}_{\mathrm{well}}$; KDE, network within 0.02 of Wiener; best target-free $\leq 0.87$ | **not supported** for most denoisers; **not supported** (better than predicted): $-0.031$ [$-0.054$, $-0.011$]; **not supported** (deterioration): $+0.164$ [$+0.141$, $+0.184$], $+0.069$ [$+0.041$, $+0.099$]; **holds**: 0.776 [0.695, 0.867] (cell-level 0.809 [0.707, 0.921]) |
| P.4 | seed-mean V6 $-$ V5 lower; R5 $-$ V5 in $[-0.006, +0.001]$; R4 $-$ V5 $\geq 0$ | **holds**: $-0.0190$ [$-0.0218$, $-0.0163$]; **holds**: $-0.0031$ [$-0.0049$, $-0.0014$]; **holds**: $+0.0015$ [$+0.0006$, $+0.0024$] |
| P.5 | (exploratory) ensembles $+0.002..+0.006$ over seed 1; R7 $-$ R4 $\geq 0$; blend above drug mean on $\mathrm{gap}_w$ with $w \in [0.3, 0.7]$; R10 $-$ R5, R12 $-$ R7 in $[0, +0.004]$ | V5 **holds** ($+0.0032$ [$+0.0022$, $+0.0043$]), R4 **not supported** ($+0.0014$ [$+0.0007$, $+0.0022$]); **holds**: $+0.0051$ [$+0.0038$, $+0.0065$]; **holds** ($+0.0241$ [$+0.0196$, $+0.0288$]), $w$ **not supported** for the Kronecker drug part (0.8, 0.7, 0.7, 0.7, 0.7); R10 never scored (its predictions were written after the scorer had run; App. V); R12 **holds**: $+0.0011$ [$+0.0001$, $+0.0023$] |
| E1.f | (fresh plates) F1 Wiener $-$ DMSO improvement; F2 $-$ none improvement, level $\leq 0.85$; F3 $-$ $\hat{\kappa}$ improvement or no clear difference; F4 $-$ $\hat{\rho}\hat{R}_{\mathrm{well}}$ no clear difference or improvement; gain over DMSO larger than on the bench; within 0.05 of fixed effects | **holds**: $-0.416$ [$-0.494$, $-0.339$]; **holds**: $-0.199$ [$-0.228$, $-0.169$] (0.801); **holds**: $-0.008$ [$-0.032$, $+0.016$]; **holds**: $-0.040$ [$-0.070$, $-0.010$]; **not supported**: $-0.346$ vs $-0.490$ (unit pairs); **not supported** (better than predicted): $-0.174$ [$-0.244$, $-0.105$] (F1–F4 read by line, as registered; post hoc, only F2 is resolved at the plate level, and F3 and F4 fail under the ratio of summed errors; main paper, Sec. 5.1) |
| E1.g | dev. fusion $\approx 0.70$, below Wiener and fixed effects; cosine gain $> 0.05$; network $\approx$ linear fusion; fresh G1 fusion $-$ Wiener improvement; G2 $-$ fixed effects improvement or no clear difference | **holds**: 0.690; **holds**: $+0.088$ [$+0.050$, $+0.127$]; **not supported**: $+0.03$ [$+0.01$, $+0.05$]; **not supported**: $+0.010$ [$-0.005$, $+0.024$]; **holds**: $-0.153$ [$-0.220$, $-0.088$] |
| P.6 | (exploratory) R7 ensemble $-$ drug mean lower bound $> 0$ (P.5 amendment 2); stacking keeps $r_{\mathrm{line}}$ within 0.01 of $M$; S1 $-$ R7 $+0.002..+0.008$; S2 $-$ S1 in $[-0.003, +0.005]$, $\mathrm{gap}_w(\hat{\delta}) \geq$ S1; S3 $-$ R7 $\mathrm{gap}_w(\hat{\delta}) > 0$; best V5+ $-$ drug mean lower bound $> 0$ | **not supported** narrowly: $+0.00492$ [$-0.00003$, $+0.01019$]; holds trivially ($w = 0$); **not supported**: $+0.00159$ [$+0.00004$, $+0.00305$]; **not supported**: $-0.0021$ [$-0.0037$, $-0.0006$]; **not supported**: $-0.0009$ [$-0.0023$, $+0.0006$]; **holds**: $+0.0052$ [$+0.0004$, $+0.0103$] (S1) |
| I.3 | ESM view gain $+0.015..+0.03$; alignment above the 3D view; occupancy $+$ ESM $-$ occupancy in $[0, +0.008]$ | **holds**: $+0.018$ [$+0.011$, $+0.026$]; **not supported** (no clear difference; alignment 0.062 [0.036, 0.104] vs 0.066 [0.051, 0.088] for the 3D view); **not supported**: $-0.0030$ [$-0.0060$, $-0.0001$] |
| E1.z | $\hat{\rho}$ with a DMSO-free instrument within 0.05; decision Z1 no clear difference | premise void: the instrument was never built from shifts (no run; App. V) |
| E1.n | near-Gaussian plate states; every fresh $N_k$ matches the Wiener filter; residual network $\approx$ Wiener | **holds**: 17/20, 16/20; **not supported**: $-0.019$ [$-0.030$, $-0.008$], $-0.023$ [$-0.034$, $-0.013$], $-0.022$ [$-0.033$, $-0.011$] (improvements; the per-component Gaussian gives the gain: $-0.019$ [$-0.031$, $-0.008$]); **holds**: $+0.000$ [$+0.000$, $+0.000$] |
| E1.dr | development linear DR $\approx$ fusion; fresh DR1 (DR $-$ Wiener) improvement or no clear difference; DR2 (DR $-$ fusion) improvement or no clear difference | **not supported**: 0.841 vs 0.690; **not supported**: $+0.034$ [$+0.008$, $+0.061$]; **holds**: $+0.024$ [$-0.003$, $+0.051$] |
| P.8 | (exploratory) denoised skeleton $-$ raw: $r_{\mathrm{line}}$ and MSE improvement, $\mathrm{gap}_w$ no clear difference; full model: $r_{\mathrm{line}}$, MSE no clear difference or small improvement, $\mathrm{gap}_w$ no clear difference | **not supported**: $-0.0137$ [$-0.0164$, $-0.0111$], $-0.00005$ [$-0.00026$, $+0.00016$], $-0.0058$ [$-0.0102$, $-0.0017$]; **not supported**: $-0.0007$ [$-0.0013$, $-0.0002$]; **holds**: MSE and $\mathrm{gap}_w$, no clear difference ($\mathrm{gap}_w$ $+0.0001$ [$-0.0007$, $+0.0009$]) |

### V Protocols of Addenda and Their Outcomes

For every addendum that the main paper or Part I cites, this appendix gives what was fixed in advance, the decision rule and the outcome, grouped in the order of the main paper; App. U lists the addenda by date.

#### Plate pairs (main paper, Sec. 5.1)

**Neural bridge (NPS).** Bridge in the 20 bridge components; set encoder over the unit's DMSO latent cells, MLP head, linear head on $W_u$ as the linear special case. Objective (Sec. Ext. 3.1): Gaussian kernel on $Z$ (median bandwidth), all pairs $i \neq j$ kept (masking same-unit pairs made the objective unbounded below, P.d4), residuals centred within (line, component), ridge $\lambda \times \mathrm{mean}_u \|\bar{w}_u\|^2/K$ with $\lambda \in \{10^{-4}, 10^{-3}, 10^{-2}, 10^{-1}, 1\}$ (P.d1, extended at P.d5). Selection by 5-fold unit-held-out cross-fitting (folds over units; early stopping on held-out units scored with group means over training and held-out rows, P.d5); final bridge refit on all fit rows with the chosen $\lambda$ for the median best step. Linear references: 2SLS with line or (line, component) centring, fitted on the same rows. The unit-held-out cross-validated moment risks of NPS, the two 2SLS references and no proxy ($c = 0$) were compared over unit folds (training rows; ledger import[L]): NPS $-$ 2SLS (line) $-0.0060$ (sd 0.0070 over 5 unit folds), NPS $-$ 2SLS (line, component) $-0.0014$ (sd 0.0043); no proxy has risk 0.0901. *NPS skeleton* (the skeleton of V6, V6$^*$, V6_nosep and of the contrasts of Addendum T.post): the linear skeleton of the predictor with its plate correction $V(\hat{\Gamma} - I)V^\top w_u$ replaced by this bridge's $c_\phi(u)$ of the unit's training DMSO cells, fitted on the training rows of the inner split.

**E1 / E1b / E2 / E5.** E1: per pair, the predicted plate difference of each estimator against the observed $Y_{d,(p,l)} - Y_{d,(p',l)}$; relative error and cosine; 5 folds by base drug name (salt forms of one drug kept together), every estimator refit without the fold's drugs; drug bootstrap (2,000, seed 2061), with unit-pair and plate-pair blocks added post hoc (P.d6). E1b: centred bootstrap of $\|\hat{\Gamma}_{\text{free}} - I\|_F$ (500 refits); within-line DMSO-set shuffles (20) for NPS. E2: Pearson correlation with targets centred at the centroid of all perturbed rows of the line (raw $Y$, primary) and of $Y - W$ (secondary). E5: GEARS decisions recomputed with each perturbed gene removed from the read-out (where it is measured: 516 of 1,360 K562 and 820 of 1,920 RPE1 keys).

**Plate-pair follow-ups E1.k, E1.r, E1.t (registered after E1's results and before their own runs, so post hoc in motivation; on development pairs; E1.t amended after E1.r, so partly post hoc; training rows only).** All three reuse E1's pairs, folds, metrics and bootstrap and reproduce E1's shared estimators exactly. *E1.k* (requested in review): $\hat{\kappa}_f = \sum \langle \Delta w, \Delta y \rangle / \sum \|\Delta w\|^2$ over the training-fold pairs, $\Delta w$ the raw DMSO difference and $\Delta y$ the target, applied to fold $f$ ($\hat{\kappa} =$ 0.512–0.618); a per-line version shrunk to the fold scalar adds nothing. Predictions: $\kappa$ in $[0.90, 1.00]$ not supported (better than predicted), neural bridge $- \kappa$ with no clear difference: not supported ($+0.110$ [$+0.076$, $+0.152$]), fixed effects $- \kappa < 0$ held by drug ($-0.081$ [$-0.154$, $-0.003$]) but reverses by unit pair. *E1.r* (Prop. S1(ii), Prop. S5(b)): $\hat{R}$ from 20 random splits of each unit's DMSO cells (Spearman–Brown on the pair-weighted half correlation, training-fold pairs), $\hat{\rho} = \mathrm{tr}\, \hat{\Gamma}_{\text{free}}/K$ of E1's free bridge; $\hat{\rho}\hat{R} \times$DMSO 0.915, $\hat{R} \times$neural bridge 0.867. Predictions: $\rho \in [0.70, 0.95]$ held; $R \in [0.55, 0.85]$ not supported (0.878–0.883); $\hat{\rho}\hat{R}$ within $\hat{\kappa} \pm 0.1$ not supported; $\hat{\rho}\hat{R} \times$DMSO $- \kappa$ with no clear difference: not supported ($+0.079$ [$+0.048$, $+0.114$]); $\hat{R} \times$neural $-$ neural $< -0.05$ held ($-0.080$ [$-0.103$, $-0.059$]); $\hat{R} \times$neural $- \kappa$ with no clear difference: not supported ($+0.031$ [$+0.011$, $+0.053$]); a per-pair $R$ had no power. Post hoc: the two DMSO wells as halves give $\hat{R}_{\text{well}} =$ 0.683–0.694 ($\hat{\rho}\hat{R} \times$DMSO with it: 0.823). $\hat{\Gamma}_{\text{free}}$ is far from scalar (off-diagonal share of its norm 0.427 in the first fold), so $\hat{\rho}$ is a summary. *E1.t* (Prop. S1(iii); written before any code, amended the same day after E1.r's post hoc finding, so partly post hoc): 300 units (50 lines $\times$ 6 plates), two training DMSO wells each. Noise models: PRIMARY (amended) $\Sigma_u = f_u T_l + S_u/n_u$ with $T_l$ the between-well covariance pooled within line and eigen-floored, SECONDARY (as registered) $\Sigma_u = S_u^{\text{tot}}/n_u$; cell covariances shrunk toward the line pool with 20 pseudo-degrees of freedom. $\Sigma_c$: pooled within-line cross-covariance of split halves (wells for PRIMARY, cells for SECONDARY), 20 splits. Denoisers: Wiener; KDE over the other units' line-centred proxies with bandwidth $\Sigma_u$; MLP $[w, \log \mathrm{diag}\, \Sigma] \to 128 \to 128 \to 20$ (SiLU), denoising score matching with total noise $(1 + \tau)\Sigma_j$, $\tau$ log-uniform on $[0.05, 3]$, Adam $10^{-3}$ cosine, 5,000 steps. Bridges: $\hat{\rho}$, $\hat{\Gamma}_{\text{free}}$, and the neural bridge scaled by the per-pair factor $\|\hat{c}_a - \hat{c}_b\|/\|w_a - w_b\|$ (an approximation; no refit). Predictions: every denoiser improves on the neural bridge by $\geq 0.05$: not supported for most of them; Wiener with $\hat{\rho}$ within 0.02 of $\hat{\rho}\hat{R}_{\text{well}} \times$DMSO not supported (better than predicted, $-0.031$ [$-0.054$, $-0.011$]); kernel and network within 0.02 of Wiener not supported (deterioration); best target-free $\leq 0.87$ held (0.776 [0.695, 0.867]; cell-level 0.809 [0.707, 0.921]). The gain of the best estimator over $\hat{\rho}\hat{R}_{\text{well}} \times$DMSO has two parts: the well-level noise model (well minus cell noise, same denoiser and bridge, $-0.034$ $[-0.060, -0.011]$) and per-direction instead of scalar shrinkage (Wiener with the scalar bridge $\hat{\rho}$ minus $\hat{\rho}\hat{R}_{\mathrm{well}}\times$DMSO, $-0.031$ $[-0.054, -0.011]$). A synthetic check with the data's own covariances found that the network learns the Wiener slope only with many more units than the data have and memorises them otherwise, so the failure is sample size, not code; its output is in no imported file, so its numbers are not reported. By plate component (App. H.1): plates 3, 9, 12 and 13 (583 pairs, 13 drugs): every DMSO-based estimator has a higher mean relative error than no correction (DMSO 2.024 [1.490, 2.539], $\hat{\kappa}$ 1.335 [1.044, 1.646], Wiener 1.142 [0.938, 1.352], no clear difference from no correction; fixed effects 1.140 [0.945, 1.356]; noise ceiling 0.322 [0.227, 0.418]); plates 6 and 14 (1,667 pairs, 43 drugs; same-layout plates, so by inference same-well pairs, Sec. Ext. 6.2): DMSO 0.991 [0.827, 1.180] (no clear difference from no correction), and Wiener 0.665 [0.614, 0.730] matches the fitted scalar (0.685 [0.624, 0.760]) and fixed effects (0.639 [0.557, 0.739]; noise ceiling 0.339 [0.304, 0.375]).

**Fresh-plate test (Addendum E1.f; pre-registered).** Written after the review of an earlier version and a metadata-only count, before any expression value of a pair was read. Data: the 8 Tahoe plates outside the bench (plates 1, 2, 4, 5, 7, 8, 10 and 11), training groups only (validation and test groups stay sealed). Pairs: one drug, dose and line on two of these plates, $\geq 10$ treated cells each: 1,630 pairs, 1,151 unit pairs, 28 plate pairs, 50 lines, 4 drugs at 0.05 $\mu$M and 0.5 $\mu$M (Adagrasib 1,392; Afatinib, Binimetinib and Trametinib 238 together). The bench genes and basis reproduced exactly, so the development estimates were used frozen: $\hat{\Gamma}$ the mean of the 5 fold bridges ($\hat{\rho} = 0.817$), $\hat{\kappa} = 0.573$; the neural bridge was not used. Noise covariances re-estimated from the new units' DMSO wells only (400 units, two wells each, median 40 cells; $\hat{R}_{\mathrm{well}} = 0.782$); the settings file was hashed before any truth was computed. Estimators: none; DMSO; $\hat{\kappa}\times$DMSO; $\hat{\rho}\hat{R}_{\mathrm{well}}\times$DMSO; the Wiener estimator with well-level (primary) and cell-level noise; fixed effects refitted for each pair without the pair's drug (defined on 555 pairs: the new plates share few drugs); a labelled extra, $\hat{\Gamma}$ on raw DMSO (0.988 [0.934, 1.046]). Inference: line-cluster bootstrap (2,000 draws, seed 2061); sensitivities by plate pair and unit pair. Decisions (lines / plate pairs / unit pairs / lines without Adagrasib): F1 Wiener $-$ DMSO $-0.416$ $[-0.494, -0.339]$ / $-0.346$ $[-0.489, -0.215]$ / $-0.346$ $[-0.394, -0.296]$ / $-0.919$ $[-1.149, -0.703]$; F2 $-$ none $-0.199$ $[-0.228, -0.169]$ / $-0.213$ $[-0.266, -0.160]$ / $-0.214$ $[-0.229, -0.198]$ / $-0.109$ $[-0.165, -0.053]$; F3 $-$ $\hat{\kappa}$ $-0.008$ $[-0.032, +0.016]$ / $+0.011$ $[-0.024, +0.045]$ / $+0.010$ $[-0.005, +0.026]$ / $-0.152$ $[-0.219, -0.091]$; F4 $-$ $\hat{\rho}\hat{R}_{\mathrm{well}}$ $-0.040$ $[-0.070, -0.010]$ / $-0.015$ $[-0.064, +0.031]$ / $-0.016$ $[-0.034, +0.004]$ / $-0.229$ $[-0.315, -0.149]$. Secondary: $-$ fixed effects $-0.174$ $[-0.244, -0.105]$ (without Adagrasib $+0.007$ $[-0.049, +0.065]$); well- minus cell-level noise $-0.001$ $[-0.009, +0.006]$ (unit pairs $+0.007$ $[+0.003, +0.011]$). Predictions: F1 improvement, F2 improvement with level $\leq 0.85$, F3 improvement or no clear difference, F4 no clear difference or improvement **hold**; gain over DMSO larger than on the bench **not supported** (unit pairs $-0.346$ vs $-0.490$; lines vs the bench's drug clusters $-0.455$); within 0.05 of fixed effects **not supported** (better than predicted). Per drug (descriptive; DMSO / $\hat{\kappa}$ / Wiener): Adagrasib 1.073 / 0.744 / 0.774; Afatinib 0.977 / 0.658 / 0.669; Binimetinib 2.799 / 1.443 / 1.126 (every estimator has a higher error than none); Trametinib 1.790 / 1.076 / 0.874. On high-signal pairs (noise ceiling below 0.5; selected on the outcome, descriptive) the scalars have a lower error than the Wiener estimator (F3 $+0.085$ $[+0.058, +0.113]$, F4 $+0.091$ $[+0.059, +0.123]$). Caveats: Adagrasib at 0.05 $\mu$M supplies most pairs and was used in the held-out-compound test (H3$'$), so the analysis without it was part of the registration; the other drugs lie on 4 plate pairs; intervals treat $\hat{\Gamma}$, $\hat{\kappa}$ and the covariances as fixed.

**Oracle-length floors and fusion (Addendum E1.g).** Floors (post hoc, use the truth): per pair, the best length along an estimator's direction leaves a relative error of $1 - \cos^2$; drug means: DMSO direction 0.562 (also every scalar shrink of it), ridge bridge 0.566, free bridge 0.589, neural bridge 0.589, fixed effects 0.540. **Overturned**: a first version of this analysis used $\sqrt{1 - \cos^2}$, which bounds the square root of our relative error, and so read the Wiener estimate as close to its floor; with the correct floor it is well above it (0.776 against 0.562). Fusion (pre-registered before the fresh-plate result existed): $\hat{g}_1$ the Wiener estimate with posterior covariance $V_1$, $\hat{g}_2$ fixed effects with a split-half covariance $V_2$ over the drugs shared by the two plates (20 splits); full-matrix, diagonal and trace variants; a supervised network weight (2$\times$32, SiLU) and a supervised scalar as references; fallback to the Wiener estimate where $V_2$ is undefined. Development pairs (exploratory, drug clusters): fusion 0.690 [0.608, 0.776] (cosine 0.581; $-$ DMSO cosine $+0.088$ $[+0.050, +0.127]$), $-$ Wiener $-0.086$ $[-0.125, -0.049]$, $-$ fixed effects $-0.065$ $[-0.124, -0.027]$; network $-$ linear fusion

$+0.03$ $[+0.01, +0.05]$ (predicted no clear difference: not supported; printed to two decimals because the supervised network is not bit-reproducible, App. X); oracle-length floor along DMSO 0.562 [0.523, 0.601]. New plates (pre-registered on fresh plates for linear fusion; line clusters): fusion active on 237 of 1,630 pairs (fixed effects defined on 555); G1 fusion − Wiener $+0.010$ $[-0.005, +0.024]$ (predicted improvement: **not supported**; on the fused pairs $+0.054$ $[+0.011, +0.099]$); G2 fusion − fixed effects $-0.153$ $[-0.220, -0.088]$ (predicted improvement or no clear difference: holds, mostly inherited from the Wiener estimate; without Adagrasib $+0.024$ $[-0.011, +0.061]$). Diagnostics: realised over predicted error variance is 7.5 ($V_1$) and 14.2 ($V_2$) on the development pairs, 3.9 and 4.9 on the new plates, so the plug-in weights over-trust the less calibrated estimate; with the pair drug left out most new plate pairs share very few drugs. Exploratory: the supervised scalar weight − Wiener on the new plates $-0.024$ $[-0.043, -0.008]$. Reading (inference): fusion improves the direction where many drugs link the plates, but its target-free version needs calibrated variances and does not transfer to sparsely linked plates.

**Regularised nonlinear denoisers (Addendum E1.n; fresh plates pre-registered, development exploratory).** Four denoisers composed with the free bridge and the well-level noise, each cross-fitted by unit folds and frozen and hashed before any fresh truth: A, the Wiener score plus a penalised residual network (selected by held-out denoising score matching); B, per-component one-dimensional score networks; C, a per-component Gaussian-mixture prior (1–3 components by held-out likelihood); D, a per-component NPMLE prior; C and D use Tweedie’s formula. Kurtosis diagnostic (no target): absolute excess kurtosis below one in 17/20 (development) and 16/20 (fresh) components, maximum 1.9 (prediction “near-Gaussian”: holds). Fresh decisions $N_k$ = denoiser − Wiener (line clusters): A $+0.000$ $[+0.000, +0.000]$ (the residual was never selected; 0 steps), B $-0.019$ $[-0.030, -0.008]$, C $-0.023$ $[-0.034, -0.013]$, D $-0.022$ $[-0.033, -0.011]$ (prediction “no clear difference for every $N_k$”: **not supported**: B, C and D improve); without Adagrasib B, C and D show no clear difference (means $+0.017$ to $+0.024$). Development pairs (exploratory, drug clusters): B $-0.017$ $[-0.025, -0.008]$, C $-0.015$ $[-0.023, -0.006]$, D $-0.012$ $[-0.020, -0.004]$; per-component Gaussian − Wiener $+0.014$ $[-0.007, +0.038]$. Decomposition (an implementation reference fixed before the run, not a registered decision): the per-component Gaussian alone − Wiener $-0.019$ $[-0.031, -0.008]$; mixture − per-component Gaussian $-0.004$ $[-0.014, +0.005]$; the mixture chose one component in 70% of the development fits. In a Gaussian simulation with the real noise, separability itself costs (mean squared error over noise 0.614 vs 0.391 for the full Wiener filter), so the real-data gain is a property of the estimated noise matrix, not of the prior (our reading, untested).

**Doubly robust correction (Addendum E1.dr; fresh plates pre-registered, development exploratory).** Per pair, the estimate is the outcome-bridge difference plus a Riesz-representer-weighted residual of the shared drugs, $(h_a - h_b) + \mathbb{E}_n[q(Z)(\lambda_u - h_u)]$, with $h$ the Wiener estimate and $\lambda_u$ the fixed-effect unit effects; $q$ by Riesz regression on the instrument (linear or Gaussian-kernel ridge), regularisation chosen by held-out Riesz loss, no outcome used [Cui et al., 2024, Chernozhukov et al., 2022, Kallus et al., 2026]. With an unregularised, unit-separating $q$ the estimate equals fixed effects; with $q = 0$ it is the Wiener estimate. Development: linear 0.841 (− Wiener $+0.065$ $[+0.023, +0.113]$), kernel 0.754 (− fixed effects $-0.002$). Fresh, $q$ active on the 555 pairs where fixed effects are defined: DR1 linear − Wiener $+0.034$ $[+0.008, +0.061]$ (on the active pairs $+0.105$ $[+0.058, +0.155]$); DR2 linear − fusion $+0.024$ $[-0.003, +0.051]$ (active pairs $+0.083$ $[+0.032, +0.134]$). Predictions: development linear $\approx$ fusion **not supported**; DR1 improvement or no clear difference **not supported**; DR2 improvement or no clear difference holds (CI includes 0). Reading (inference): the selected $q$ keeps almost all (kernel) or almost none (linear) of a pair’s own fixed-effect contrast (the shares are in no imported file), so the estimate is either fixed effects or a global correction; the Riesz loss never sees the residuals’ noise, so it cannot learn a trust weight. The planned Riesz moment in our model’s loss (Addendum P.9) would reuse this $q$ and is reconsidered.

**Held-out compound (Addendum A, H3$'$; pre-registered; corrected).** Adagrasib (any dose) removed from the PCA, $W$, $Z$ and every $\Gamma$ fit on all plates; evaluation rows: Adagrasib 0.05 $\mu$M in training lines with $\geq 3$ plates (557 rows, 40 lines). Within each line the plate deviations from the line’s cross-plate mean are predicted by the full bridge ($\Gamma\, dW$), by DMSO subtraction ($dW$) and by 0; primary metric: per-line mean squared-error gain over DMSO subtraction, bootstrap over lines. Gains (`gain_vs_additive`, `bridge_full` of `adagrasib_allplates.json`, release group `adagrasib`; $k$ from its `config.yaml`): $+0.147$ $[+0.102, +0.194]$ ($k = 5$), $+0.164$ $[+0.110, +0.229]$ ($k = 10$, registered), $+0.260$ $[+0.186, +0.335]$ ($k = 20$). The registered prediction (little gain or a loss on most lines) is not supported, in the bridge's favour. **Correction.** An earlier release reported values from a run of 2026-10-19, made before the validation seal, that also scored, as Addendum A registered (“train+validation lines”), the evaluation rows of 5 validation lines (70 rows). The seal-safe rerun scores training lines only and records those rows as not scored. Every gain stays positive with an interval above 0, the ordering over $k$ is unchanged, and the registered $k = 10$ gain is slightly larger than in that report.

#### Transfer and leak (Sec. 5.2)

**Instrument check (Addendum E1.z; no run).** The addendum feared that the instrument was built from shifts against the same DMSO mean, $Z_{u,-d} = \mathrm{median}_j(Y_j - W_u)$, which would carry $-e_u$. **Premise void**: the code takes the median of the other drugs' line-centred raw means, $V^\top(Y_j - B_l)$, never $Y_j - W_u$ (the instrument function of the skeleton code, which the development and fresh-plate paths both call), so every reported value already uses an instrument free of the reading noise $e_u$ and nothing changes; the worry is **overturned**. For the record (synthetic check only; its output is in no imported file): a shift-based $Z$ would bias $\hat{\Gamma}$ toward 0. Untested dependences remain: the basis rows $\mathcal{B}$ of $V$ include the unit's DMSO rows (Eq. (S24)); DMSO and nearby treated wells may share position effects. A salt twin or a close fingerprint analogue of a drug can enter its instrument median; this one was checked (App. L.1, Table S41): rebuilt without them (372 rows change their instrument), the instrument gives $\hat{\rho}_{\mathrm{2SLS}} = 0.719$ and plate-clustered $p = 0.146$, as before.

#### Predictor (Sec. 5.4)

**Separable variant (V6).** $f_1$: adaLN residual blocks conditioned on the drug embedding, the measured signature and the line one-hot, no plate input; depth 6, width 256 (registered 512; CPU only, P.d3); V6$^*$, the shallow variant chosen for the test look: 2 blocks of width 256 (as recorded by the test look). V6, V6$^*$ and V6_nosep run on the NPS skeleton (above); V6_lin is V6 on the linear skeleton; V6_nosep feeds $\mathrm{ctx}_u$ and the skeleton to $f_1$. Losses, optimiser, steps and checkpointing as V5. Every V6 decision is a seed-1 decision; seeds 2–3 (Addendum P.4) are reported below as seed means.

**Sealed test (Addendum T).** Test bench with training and validation rows bit-identical to the development bench and a sealed test-target hash. Reference set $\mathcal{O}(r)$: up to 20 other drugs of the unit among training and test rows (validation rows excluded). One scoring run, logged and hashed; a rerun only for a logged code bug. Energy distances are not computed on test rows.

**Our model on the test (Addendum T.post; post hoc, descriptive, no new look).** From the logged per-row scores of the one look (hash-checked; no target re-read, no prediction re-scored), paired drug bootstrap as in T. Primary (salt twins excluded), V5 minus: drug mean $-0.0065$ [$-0.0116$, $-0.0012$], $r_{\mathrm{line}}$ $+0.104$ [$+0.099$, $+0.109$], MSE $-0.00506$ [$-0.00566$, $-0.00452$]; linear skeleton $+0.0301$ [$+0.0256$, $+0.0345$], $+0.024$ [$+0.021$, $+0.028$], $-0.00225$ [$-0.00267$, $-0.00188$]; NPS skeleton $+0.0306$ [$+0.0261$, $+0.0352$], $+0.026$ [$+0.022$, $+0.029$], $-0.00220$ [$-0.00259$, $-0.00184$]; Kronecker full $+0.0302$ [$+0.0258$, $+0.0348$], $+0.018$ [$+0.014$, $+0.021$], $-0.00112$ [$-0.00142$, $-0.00084$]; Kronecker drug part $-0.0251$ [$-0.0312$, $-0.0191$], $+0.105$ [$+0.099$, $+0.110$], $-0.00441$ [$-0.00486$, $-0.00398$]. All 1,747 rows give the same labels for every contrast (e.g. drug mean $-0.0061$ [$-0.0108$, $-0.0013$], Kronecker drug part $-0.0239$ [$-0.0292$, $-0.0184$]). The contrasts of an analysis are not adjusted for multiplicity.

**Secondary contrasts of the separable variant (Sec. Ext. 6.5).** V6 (inner split, seed 1): V6 $-$ V5 on $\mathrm{gap}_w(\hat{\delta})$ $-0.0182$ [$-0.0210$, $-0.0155$], $r_{\mathrm{line}}$ $-0.0151$ [$-0.0168$, $-0.0134$], MSE $+0.00074$ [$+0.00062$, $+0.00085$], energy distance $+0.1508$ [$+0.1372$, $+0.1634$] (predicted $\leq 0$; hold rows, lower is better: V5 0.126, V6 0.277, V6$^*$ 0.212; V6 is still below every translated-control baseline, 0.363–0.738); V6 $-$ drug mean on $r_{\mathrm{line}}$ $+0.0875$ [$+0.0835$, $+0.0920$], MSE $-0.00433$ [$-0.00487$, $-0.00389$]; V6_lin $-$ V6 $-0.0015$ [$-0.0024$, $-0.0004$]; V6$^*$ $-$ V6 $+0.0063$ [$+0.0050$, $+0.0076$]; per-variant inner $\mathrm{gap}_w$: V6 0.1041, V6_lin 0.1027, V6_nosep 0.1014, V6$^*$ 0.1104 (V6$^*$ is the shallow variant). Sealed test (salt twins excluded; $\mathrm{gap}_w$ levels: Kronecker drug part 0.1459, drug mean 0.1273, V5 0.1208, V6$^*$ 0.1044): V6$^*$ against Kronecker $+0.0138$ [$+0.0107$, $+0.0169$], Kronecker drug part $-0.0415$ [$-0.0481$, $-0.0352$], NPS skeleton $+0.0143$ [$+0.0119$, $+0.0169$], linear skeleton $+0.0137$ [$+0.0111$, $+0.0165$]; $r_{\text{line}}$ vs V5 $-0.015$ [$-0.016$, $-0.013$]; MSE vs V5 $+0.0007$ [$+0.0006$, $+0.0008$]. All 1,747 rows: V6$^*$$-$V5 $-0.0158$ [$-0.0184$, $-0.0132$], V6$^*$$-$drug mean $-0.0218$ [$-0.0266$, $-0.0173$]; the secondaries keep their direction (Kronecker $+0.0139$ [$+0.0109$, $+0.0169$], its drug part $-0.0396$ [$-0.0453$, $-0.0340$], NPS skeleton $+0.0145$ [$+0.0121$, $+0.0168$], linear skeleton $+0.0140$ [$+0.0115$, $+0.0165$]; $r_{\text{line}}$ vs drug mean $+0.089$ [$+0.085$, $+0.093$], vs V5 $-0.014$ [$-0.015$, $-0.012$]; MSE vs drug mean $-0.0043$ [$-0.0049$, $-0.0038$], vs V5 $+0.0007$ [$+0.0006$, $+0.0008$]). The test-mode hold-out histories are within $7.18 \times 10^{-4}$ (V5) and 0.010 (V6$^*$) of the development runs, with the same best steps (14,000 / 6,000).

**Addendum P.3 (exploratory, post hoc).** Written after the Addendum P result, on the same inner split (seed 1, width 256), with new prediction files and no validation or test row, so it cannot change V6$^*$ or the test look. *Observation* (training logs of the P runs, which this build does not read; an earlier release quoted values from them): every V6 variant reaches a lower training bridge-matching loss than V5 by the last step, while its hold-out MSE (the checkpoint criterion) stops improving early; V5's is still falling at the last step. *Runs*: R1 V6$^*$ with AdamW, learning rate $10^{-3}$ cosine to $5 \times 10^{-5}$, weight decay 0.05, dropout 0.1 in each $f_1$ block; R2 the same for V6; R3 V6$^*$ with Adam, $3 \times 10^{-4}$ cosine, no regularisation; R4 V5 with the cosine schedule. After reading the R1 / R3 training logs mid-run and before any P.3 score, R5 (V6 at $3 \times 10^{-4}$) and R6 (V5 at $3 \times 10^{-4}$, a fairness control) were added. *Results* ($\text{gap}_w$ unless stated; levels R1 0.1098, R3 0.1176, R4 0.1243, R5 0.1192, R6 0.1105; V5 seed-1 rerun 0.1222): R1 $-$ V6$^*$ $-0.0006$ [$-0.0017$, $+0.0005$]; R1 $-$ V5 $-0.0125$ [$-0.0155$, $-0.0098$]; R3 $-$ V6$^*$ $+0.0072$ [$+0.0059$, $+0.0086$]; R3 $-$ V5 $-0.0046$ [$-0.0069$, $-0.0024$], MSE $-0.00006$ [$-0.00019$, $+0.00005$]; R3 $-$ drug mean $-0.0083$ [$-0.0128$, $-0.0033$]; R4 $-$ V5 $+0.0021$ [$+0.0008$, $+0.0034$]; R4 $-$ drug mean $-0.0015$ [$-0.0060$, $+0.0035$]; R6 $-$ V5 $-0.0117$ [$-0.0144$, $-0.0091$]; R3 $-$ R6 (both $3 \times 10^{-4}$) $+0.0071$ [$+0.0052$, $+0.0093$], MSE $-0.00033$ [$-0.00050$, $-0.00019$]. R2 $-$ R1 $-0.0036$ [$-0.0044$, $-0.0029$]; R5 $-$ R3 $+0.0016$ [$+0.0011$, $+0.0021$]; R5 $-$ V6 $+0.0151$ [$+0.0133$, $+0.0170$]; R5 $-$ V5 $-0.0030$ [$-0.0052$, $-0.0009$]. *Predictions*: R1 $-$ V6$^*$ $> 0$ not supported (weight decay and dropout lower the logged hold-out MSE, but not $\text{gap}_w$); R1 $-$ V5 with no clear difference: not supported (deterioration); R3 between V6$^*$ and R1 not supported (R1 matches V6$^*$; R3's level is above both); R4 $-$ V5 with no clear difference: not supported (a small improvement); R2 $-$ R1 no clear difference or deterioration held; R5 and R6 had no written prediction. *Reading* (speculative): the step size, not missing regularisation, drives the Addendum P deficit. The lower rate does not help V5, which under-trains at $3 \times 10^{-4}$ within 15k steps (its $10^{-3}$ curve was still falling), so at a matched rate V6$^*$ scores above V5, while at each family's best tried optimiser V5 (R4) stays ahead of V6$^*$ (R3). “V6 vs V5” is therefore an optimiser-dependent ranking: the Addendum P / T result holds for the pre-registered shared optimiser and for the best tried per family, not for every matched setting; the earlier reading “over-fitting under V5's optimiser” is not supported by R1. At $3 \times 10^{-4}$ six blocks score above two (R5 $-$ R3), so the Addendum P reading “depth hurts” is *overturned* outside the pre-registered rate; the best V6 tried (R5) still trails the best V5 tried (R4) and V5 itself on $\text{gap}_w$. Caveats: the configurations were chosen after seeing P, and they are scored on the hold rows that also pick the checkpoint.

**Seeds (Addendum P.4) and exploratory runs (Addendum P.5).** Training seeds 2–3 (the inner hold split stays fixed) for V5, V6, R4 (V5, cosine schedule) and R5 (V6, $3 \times 10^{-4}$); seed means are reported, and P and P.3 stay decided on seed 1. Per-seed $\text{gap}_w$: V5 0.1222, 0.1239, 0.1222; R4 0.1243, 0.1250, 0.1236; V6 0.1041, 0.1042, 0.1029; R5 0.1192, 0.1195, 0.1203. Seed-mean contrasts: V6 $-$ V5 $-0.0190$ [$-0.0218$, $-0.0163$] and V6 $-$ drug mean $-0.0221$ [$-0.0267$, $-0.0175$] (the Addendum P decisions, as registered with three seeds: unchanged; prediction “lower” holds); R5 $-$ V5 $-0.0031$ [$-0.0049$, $-0.0014$] (prediction $[-0.006, +0.001]$ holds); R5 $-$ R4 $-0.0046$ [$-0.0063$, $-0.0029$]; R4 $-$ V5 $+0.0015$ [$+0.0006$, $+0.0024$] (prediction $\geq 0$ holds); V5 $-$ drug mean $-0.0031$ [$-0.0076$, $+0.0019$]; R4 $-$ drug mean $-0.0016$ [$-0.0062$, $+0.0035$]. P.5 (exploratory; every number post hoc): R7 = R4 (V5 with the cosine schedule) trained for 25,000 steps instead of 15,000 (levels in Sec. Ext. 6.5; R7 $-$ V5 $+0.0072$ [$+0.0054$, $+0.0090$], $-$ R4 $+0.0051$ [$+0.0038$, $+0.0065$] (prediction $\geq 0$: holds), $-$ R5 $+0.0102$ [$+0.0081$, $+0.0124$]; R7 $-$ drug mean: P.6 below). Seed ensembles (mean of the predicted shifts over seeds 1–3): V5 $+0.0032$ [$+0.0022$, $+0.0043$] over its seed 1 (prediction $+0.002$..$+0.006$: holds), R4 $+0.0014$ [$+0.0007$, $+0.0022$] (below the range), R4 ensemble $-$ V5 $+0.0035$ [$+0.0021$, $+0.0050$],

V5 / R4 ensembles − drug mean $-0.0004$ [$-0.0051$, $+0.0047$] / $-0.0001$ [$-0.0048$, $+0.0051$]. Blends $p_w = (1-w)M + w\,\text{ref}$, $w \in \{0, 0.1, \ldots, 1\}$, chosen per drug fold (5 folds by base drug) on the other folds, for $M \in$ {V5, R4, R5, two ensembles} and ref $\in$ {Kronecker drug part, drug mean}: the best, R4 ensemble + Kronecker drug part ($w$ by fold 0.8, 0.7, 0.7, 0.7, 0.7), $\text{gap}_w$ 0.1499; − drug mean: $\text{gap}_w$ $+0.0241$ [$+0.0196$, $+0.0288$], $\text{gap}_w(\hat{\delta})$ $+0.0245$ [$+0.0198$, $+0.0292$], $r_{\text{line}}$ $+0.0405$ [$+0.0373$, $+0.0444$], MSE $-0.00316$ [$-0.00379$, $-0.00269$]; − V5: $+0.0277$ [$+0.0236$, $+0.0319$], $-0.0157$ [$-0.0201$, $-0.0113$], $-0.0621$ [$-0.0660$, $-0.0583$], $+0.00190$ [$+0.00165$, $+0.00213$]. V5 + Kronecker drug part ($w$ 0.8, 0.7, 0.8, 0.7, 0.8): $\text{gap}_w$ 0.1483, − drug mean $+0.0225$ [$+0.0179$, $+0.0272$]. Predictions: blend above the drug mean on $\text{gap}_w$ held; $w \in [0.3, 0.7]$ held for the drug mean, not supported for the Kronecker drug part (0.8, 0.7, 0.7, 0.7, 0.7). Later runs: R5 ensemble − R5 $+0.0010$ [$+0.0006$, $+0.0014$]; R4+R5 ensemble − V5 $+0.0017$ [$+0.0000$, $+0.0035$]; R8 (V5, $2 \times 10^{-3}$) − R4 $+0.0011$ [$-0.0000$, $+0.0023$]; R9 (V6, $5 \times 10^{-4}$) − R5 $-0.0051$ [$-0.0061$, $-0.0043$]; R10 (V6, $3 \times 10^{-4}$, 25k steps) was never scored, because its prediction file was written after the P.5 scorer had run, and is not reported (there is no R11); R12 (R4 for 40k steps): see P.6 below; R7 ensemble − drug mean: see P.6 below (predicted lower bound $> 0$). A width-512 V6 (the registered size) needs a GPU run that was not submitted.

**Addendum P.6, round 1 (exploratory; inner hold rows that also pick the checkpoints).** Written after P.5 to look for a clear gain. R7 seeds 2–3 (same configuration): − R7 $-0.0009$ [$-0.0021$, $+0.0003$] and $-0.0008$ [$-0.0019$, $+0.0004$]; the three-seed R7 ensemble − R7: $\text{gap}_w$ $+0.0014$ [$+0.0006$, $+0.0021$], $\text{gap}_w(\hat{\delta})$ $+0.0046$ [$+0.0038$, $+0.0055$], $r_{\text{line}}$ $+0.0022$ [$+0.0018$, $+0.0027$], MSE $-0.00028$ [$-0.00033$, $-0.00024$]; − drug mean: $+0.00492$ [$-0.00003$, $+0.01019$], $+0.0514$ [$+0.0457$, $+0.0572$], $+0.1114$ [$+0.1066$, $+0.1165$], $-0.00584$ [$-0.00655$, $-0.00527$] (P.5 amendment-2 prediction “lower bound $> 0$” **not supported** narrowly). R7 − drug mean: $+0.0036$ [$-0.0011$, $+0.0088$], $+0.0468$ [$+0.0413$, $+0.0523$], $+0.1091$ [$+0.1045$, $+0.1142$], $-0.00556$ [$-0.00623$, $-0.00502$]. Full blend $(1-w)\,\text{R7} + w$ Kronecker drug part, $w$ cross-fitted by drug fold (0.7, 0.7, 0.7, 0.7, 0.7): $\text{gap}_w$ 0.1528 [0.1392, 0.1676]; − drug mean $+0.0269$ [$+0.0225$, $+0.0319$], $+0.0285$ [$+0.0238$, $+0.0334$], $+0.0452$ [$+0.0418$, $+0.0490$], $-0.00343$ [$-0.00408$, $-0.00296$] (every metric improves); − R7 $+0.0234$ [$+0.0196$, $+0.0272$], $-0.0182$ [$-0.0224$, $-0.0139$], $-0.0640$ [$-0.0676$, $-0.0604$], $+0.00213$ [$+0.00187$, $+0.00239$]. Component stacking $\hat{s}_u(M) + (1-w)\hat{\delta}_M + w\hat{\delta}_K$ (only the unit-centred part mixed, $M = \text{R7}$): cross-fitted $w$ 0.0, 0.0, 0.0, 0.0, 0.0, so the stack is R7 itself; stack − full blend $-0.0234$ [$-0.0272$, $-0.0196$], $+0.0182$ [$+0.0139$, $+0.0224$], $+0.0640$ [$+0.0604$, $+0.0676$], $-0.00213$ [$-0.00239$, $-0.00187$]. Prediction “stacking keeps $r_{\text{line}}$ within 0.01 of $M$” held only trivially ($w$ by fold 0.0, 0.0, 0.0, 0.0, 0.0): component stacking is **not supported** as a way to gain $\text{gap}_w$ without the line cost. V5+ runs (seed 1, each trained as R7, with the cosine schedule for 25,000 steps; S1 and S2: unit-centred contrastive term with weight 1 and 3; S3: Wiener-denoised drug signature; S4: both; scored after the main text was fixed): S1 − R7 $+0.00159$ [$+0.00004$, $+0.00305$] (predicted $+0.002$..$+0.008$: **not supported**, below); S2 − S1 $-0.0021$ [$-0.0037$, $-0.0006$] (predicted in $[-0.003, +0.005]$ with $\text{gap}_w(\hat{\delta})$ not below S1: **not supported**, $\text{gap}_w(\hat{\delta})$ $-0.0022$ [$-0.0039$, $-0.0003$]); S3 − R7 on $\text{gap}_w(\hat{\delta})$ $-0.0009$ [$-0.0023$, $+0.0006$] (predicted $> 0$: **not supported**); S4 − S3 $+0.0026$ [$+0.0011$, $+0.0041$]; the best of S1–S4, S1, − drug mean $+0.0052$ [$+0.0004$, $+0.0103$] (predicted lower bound $> 0$: holds; best of S1–S4, seed 1). R12 (R4 for 40k steps) − R7 $+0.0011$ [$+0.0001$, $+0.0023$] (predicted $[0, +0.004]$: holds). A cross-attention version of our model (Addendum P.7) was never run.

**Denoised skeleton inside our model (Addendum P.8; exploratory, inner split, seed means 1–3).** The skeleton’s plate correction, the predictor’s ridge bridge applied to the raw proxy, is replaced by the free bridge applied to the Wiener-denoised proxy (training rows and DMSO only; the free bridge, whose $\hat{\Gamma} - I$ has mean diagonal $-0.184$ [$-0.264$, $-0.112$], replaces the ridge version); everything else as the longer-trained model R7. D0, skeleton only, denoised − raw: $\text{gap}_w$ $-0.0058$ [$-0.0102$, $-0.0017$], $r_{\text{line}}$ $-0.0137$ [$-0.0164$, $-0.0111$], MSE $-0.00005$ [$-0.00026$, $+0.00016$]. D1, full model with the denoised skeleton − the same with the raw one: $\text{gap}_w$ $+0.0001$ [$-0.0007$, $+0.0009$], $r_{\text{line}}$ $-0.0007$ [$-0.0013$, $-0.0002$]; D1 − drug mean $\text{gap}_w$ $+0.0032$ [$-0.0016$, $+0.0082$]. Predictions: only those on D1’s MSE and $\text{gap}_w$ (no clear difference) held; the consequence for the validation look (add the denoised-vs-raw contrast) was not triggered. D0 changes the bridge and the shrinkage at once; a factorial run would separate them and was not done.

##### Unseen drugs

**Unseen drugs (P.1, P.2).** Per fold, the NPS bridge, the basis, the skeleton, the instrument medians and the drug signatures are refit without the fold's drugs (the NPS bridge at the ridge and step count chosen once on the whole inner fit, held drugs included). The drug embedding $E_d$ (principal components of the fingerprints and of the target occupancy) and the drug-similarity kernels are computed once from the features of all bench drugs, held drugs included, and from no response. The unseen-drug evaluation is therefore transductive in drug features and in a few settings chosen on data that include the held drugs' training rows (the NPS bridge's ridge and step count, and the Kronecker hyper-parameters of the development bench), but no parameter fitted to responses saw a held drug's rows (Table S18). Seen drugs' $a_d$ come from the two-way model and held drugs' $\hat{a}_d$ from kernel ridge over the drug views (P.1), or the Kronecker posterior with every cell of the held drugs masked and the capped-bench hyper-parameters (those chosen in Addendum I.2 on the development bench of scGen, State and V4; App. Table S55) (P.2; seen drugs' skeleton 5-fold cross-fitted). V5k and V6 are trained per fold on the fold skeleton. V6 contrasts (P.1 V6 folds 2–4 were run later under Addendum P.4; both P.1 and P.2 are complete): P.1 V6 − KRR $+0.0006$ $[-0.0023, +0.0033]$, V6 − V5k $-0.0014$ $[-0.0041, +0.0013]$; P.2 V6 − Kronecker $+0.0018$ $[-0.0017, +0.0049]$, V5k − Kronecker $+0.0004$ $[-0.0054, +0.0059]$, V6 − V5k $+0.0014$ $[-0.0023, +0.0052]$, V6 on the Kronecker skeleton − KRR $+0.0090$ $[+0.0043, +0.0136]$. Scores on the fold's eval rows (held drugs, all lines, $\geq$20 cells), primary without the near-twin drugs (291 of 302 drugs kept); secondary all rows; sensitivity without Tanimoto $\geq 0.8$ analogues. $\mathrm{gap}_w(\hat{\delta})$ on these folds uses the fold's own eval rows for $\hat{s}_u$ and is definition-sensitive, so it is not reported in the main text.

**Protein-language-model target view (Addendum I.3; pre-registered; training drugs only).** Each drug's vector is the occupancy-weighted mean of its measured targets' ESM-2 (650M) embeddings (281 of 302 drugs covered); cosine kernel; the 5-fold leave-identity-out protocol of the drug-view study (unseen drugs; $\mathrm{gap}_w$ against the global drug mean), with a permuted-identity control. ESM view − global mean $+0.018$ $[+0.011, +0.026]$; − its permuted control $+0.020$ $[+0.011, +0.029]$ (the view counts); − the target-occupancy view $-0.010$ $[-0.019, -0.002]$; occupancy + ESM − occupancy $-0.0030$ $[-0.0060, -0.0001]$. Kernel-target alignment on training drugs ranks the views as the held-out gain does (Spearman 0.73). Predictions: gain in $[+0.015, +0.03]$ holds; alignment above the 3D-structure view not supported (no clear difference); stack − occupancy in $[0, +0.008]$ not supported (slightly negative). Reading: the language model re-encodes the measured targets; it adds no information beyond them.

#### W Concepts in Plain Words

This section is for readers without a statistics background. Each box explains one idea with an everyday picture, then says what it is in our data. It explains the ideas of the main paper's Secs. 3 to 5; plate pairs and their summaries are explained plainly in its Sec. 4. Symbols: App. Table S48; formal versions: Sec. Ext. 3, App. F and App. H; plain names: App. W.1; exact definitions of every code of a model, baseline, plate correction, score or protocol: the key of App. P.1 (Tables S49–S53).

**What is measured**

A *cell* is described by how many copies of each gene's RNA were counted (UMI counts). We keep $G = 2{,}000$ informative genes, so one cell is a list of 2,000 non-negative integers. Cells sit in *wells*; a well receives one drug at one dose (or the solvent DMSO, the control). In a pooled screen each well holds a mixture of many *cell lines*; each cell's line is read from its genotype. Wells sit on *plates*. Because counts vary with how deeply a cell was sequenced, each cell is rescaled to 10,000 total counts and log-transformed, $\tilde{x} = \log(1 + 10^4 x / \sum_g x_g)$. Averaging $\tilde{x}$ over the cells of one cell line in one well gives a *pseudobulk* profile, a vector of 2,000 numbers.

*In our data:* Tahoe-100M; a "row" $r$ is a (well, cell line) pair; its pseudobulk $Y_r \in \mathbb{R}^G$ averages the row's cells.

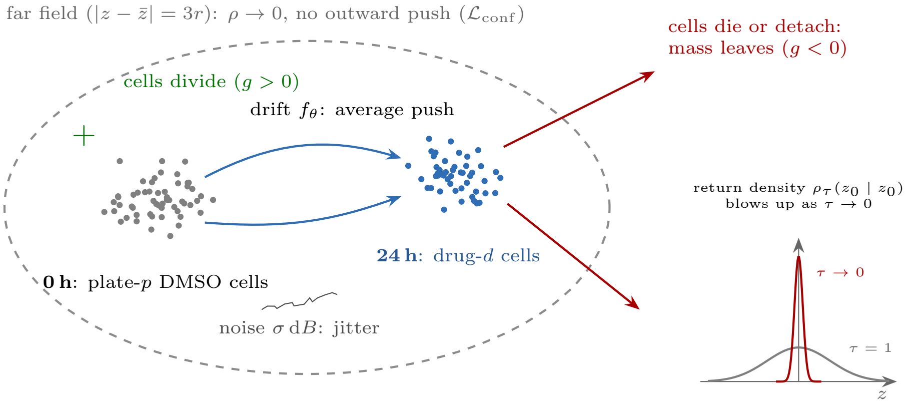


**Figure S12: What our dynamical model describes, and where $\rho$ meets infinity.** Cells (dots) start as this plate's DMSO population ($z_0 \sim \hat{P}_u$, standing in for the cells at dosing) and are carried by the drift (blue arrows) and jittered by noise to the drug population observed 24 h later; individual paths are never observed. The model assumes the cell density vanishes in the far field (dashed boundary) and that no mass enters or leaves; drug screens violate the second assumption when cells die, detach (red) or divide (green). Right: the second infinity—the density of returning to the start point diverges as the elapsed time shrinks, which is what the original duality loss differentiates (App. H).

##### The cell state and the latent space

Thousands of numbers per cell are too many to model directly, and most of them move together. We describe each cell by 50 numbers, its *state* $z$, much as a map turns a landscape into two coordinates: 20 directions along which drugs move cells and 30 along which control cells vary. Because the map is linear, a state turns back into 2,000 gene values by the same map; what lies outside these directions is not modelled by the dynamics and is carried by the linear skeleton. (An earlier model learned the map with a neural network and lost most of the drug signal in the return trip.)

*In our data:* input 2,000 log-normalised values $\to$ output $z \in \mathbb{R}^{50}$; directions fitted on training data only.

5132

##### Our dynamical model, in one picture

Picture each cell as a marble on a hilly landscape; the marble's position is the cell's state. Two forces move it: the slope (the *drift* $f$, a deterministic push toward valleys) and random shaking (the *noise*, size $\sigma$). A drug reshapes the landscape, that is, it changes $f$. Release many marbles together and they spread into a cloud. The cloud's shape at time $t$ is the *density* $\rho_t(z)$: high where many cells are, near zero where none are. Mathematically this is a stochastic differential equation (SDE),

$$\mathrm{d}\zeta_t = \left[s_r + f_\theta(\zeta_t, t; r)\right] \mathrm{d}t + \sigma(1 - t)\,\mathrm{d}B_t,$$

where $\mathrm{d}B_t$ is the random shake (the shaking fades to zero at the read-out). The catch is that sequencing destroys the cell. We see the cloud at the start only through a stand-in, the DMSO cells of the same plate and line, and at the end (the drug-treated cells, 24 h later), but never the path of any single marble (Figure S12). Here $s_r$ is the linear skeleton of row $r$ and $f_\theta$ the network's correction. The landscape is only a picture: our drift is not constrained to be the slope of any landscape, and Tahoe reads the cells at a single time, so the model is a stochastic map from control to treated cells, not the cells' real dynamics (App. T).

*In our data:* **input** the plate's DMSO cells, the drug, the cell line; **output** simulated end-point cells, decoded to 2,000-gene profiles. The drift starts from the best linear answer and the network learns only the correction.

5133

##### Why the plate is a confounder

Imagine grading the same exam in different classrooms, each with its own thermostat. A warm room lowers everyone’s score. If every student who takes “drug $d$” sits in the same room, the room’s temperature is mixed into the drug’s score and no amount of data on that one room can separate the two. In Tahoe the room is the plate: most drugs at a given dose are on a single plate.

*In our data:* a prediction that knows only the plate and line ($\hat{Y} = W_u$) is rewarded by targets centred at the centroid of all perturbed rows, because such targets keep the plate (App. Cor. S7; Sec. Ext. 6.5).

5134

##### Two thermometers: proxies, the bridge and the instrument

Hang two thermometers in the room. The *DMSO wells* feel the room but never receive the drug: an *outcome-side proxy* $W$. The *other drugs’ wells* also feel the room but never touch drug $d$’s well: a second stand-in $Z$, used as an instrument. The *bridge* $h(W, d)$ is a conversion rule: “when the DMSO thermometer reads $W$, drug $d$’s well reads $h(W, d)$”. Its slope $\Gamma = \partial h/\partial W$ is the share of the room’s deviation that reaches the drug well. $\Gamma = 1$ means all of it, which is the usual correction “subtract the DMSO mean”; a smaller $\Gamma$ means that only part of it arrives.

Why the second thermometer? Each plate has only a few DMSO wells, so $W$ is noisy, and fitting $Y$ against a noisy $W$ flattens the slope toward zero (*regression dilution*). $Z$ is a median over the plate’s other drug wells, and its noise is unrelated to $W$’s, so using $Z$ to calibrate the slope removes the flattening. A variable used this way is an *instrument*, and the fit is two-stage least squares. But this second thermometer is not clean: it is built from the other drugs’ outcomes, so it also reads their drug effects, and the plate map chose those drugs together with $d$. The corrected slope is right only as far as those effects are unrelated to drug $d$’s (App. E; App. M).

*In our data:* $W_u$: mean of the plate-line’s DMSO cells; $Z_r$: median of the other training drugs on the same plate and line.

5135

##### Identify, then denoise

The instrument removes the flattening, so its slope estimates $\Gamma$, the share of the room’s deviation that reaches the drug well, but only as far as the other drugs’ own effects inside $Z$ are unrelated to drug $d$’s. The plate map can break this, so the main paper reads the estimate as a plate-level bias and leaves open whether drug wells move less than DMSO wells (Secs. 3 and 5.2). A forecaster who reads the noisy DMSO thermometer should still not apply this slope to the raw reading. A reading far from normal is partly the room and partly the thermometer’s own jitter, so the best forecast first pulls the reading toward normal by the thermometer’s *reliability* (the share of its spread that is room, not jitter) and then applies $\Gamma$. The flattening that the instrument removed from the slope comes back, on purpose, in the forecast. With many gene programmes the pull is a matrix (a Wiener filter); with an unusual spread of rooms it is Tweedie’s formula, which needs only the slope of the log density of the readings, the *score*.

*In our data:* each unit’s DMSO mean comes from two wells. Wells differ more than cell sampling alone would say. The reliability measured by splitting a unit’s wells (0.683–0.694) is therefore lower than by splitting its cells (0.878–0.883). Only the well-level value, times the transfer, comes close to the shrink fitted to the plate-pair targets ($\hat{\rho}\hat{R}_{\text{well}} = 0.551$–$0.569$ against $\hat{\kappa} = 0.512$–$0.618$ across folds; Sec. Ext. 6.1; found post hoc). Frozen and moved to 8 new plates, outside the development bench (85% of those pairs are one compound, Adagrasib), the Wiener version still removed about a fifth of the plate error (0.801 against 1), as pre-registered and read by line. Adagrasib’s rows on those plates had been used before, in the held-out-compound test. Without seeing a target, it tied the fitted shrink under the registered summary; under the ratio of summed errors (post hoc) the fitted shrink errs less.

5136

##### Direction and length

A plate correction is an arrow in gene space, and the true plate difference is another arrow. The error has two parts: the angle between them (direction) and how far the correction goes (length). Shrinking a DMSO arrow, by one factor or by a Wiener filter, fixes the length but not the angle, like walking the right distance in a slightly wrong direction. For a fixed direction even the best

5137

length leaves a squared relative error of $1 - \cos^2$ of the angle; only an arrow built from other information, such as other drugs measured on both plates, can point better, and combining two arrows helps only if one knows how much to trust each.

*In our data:* every linear DMSO-based correction has mean cosine 0.493–0.509 with the truth, fixed effects 0.575; along DMSO the best length would reach 0.562, the Wiener estimate reaches 0.776 (Fig. S7).

5138

**Slope and swirl: what $\Gamma$ and its antisymmetric part mean**

$\Gamma$ is a matrix acting on gene programmes. Multiply it by the control covariance $\Sigma_0$ and split the product into a symmetric part, a pure *slope* (pushing along a programme moves that programme), and an antisymmetric part, a *swirl* (pushing programme A moves programme B, and pushing B moves A the opposite way). Physics says the swirl is zero, at long times, when the cell population has no net circulation (*detailed balance*). A non-zero swirl at long times and without selection is the fingerprint of a probability current (App. H). The *antisymmetric share* $\alpha^{\mathrm{as}}$ is the size of the swirl divided by the size of the whole.

5139

**Densities that “vanish at infinity”, and what breaks it**

Almost every identity in the latent model comes from integrating by parts, which throws away whatever happens at the edge of the space. That is safe only if almost no cells are infinitely far away and nothing flows in or out there. A drug screen breaks the second condition in two ways. Cells die or detach, so the population we sequence is the selected survivors; and cells divide, so some states multiply faster than others. App. H.12 shows that the survivors’ average then moves as if there were an extra force, even when there is none.

5140

**Train, validation and test sets**

Think of a textbook, a practice exam and a final exam. Training data fit every parameter. Validation data were used to compare models during development and give the development-validation numbers of the paper; since 2026-10-21 they are sealed too, and they were looked at once more, in a registered look. Test data are sealed: no model was fitted or chosen on them, and their targets were scored *once*, after every choice was frozen. Every look at a sealed set is listed in the look ledger (Table S76).

*In our data:* the unit of splitting is a (drug, cell line) pair, with all its doses kept together. Every drug is seen in training with other cell lines, so the task is a known drug in a new cell-line context (Sec. Ext. 5).

5141

**How a prediction is scored**

Take three genes. The plate’s DMSO profile is $W = (1, 1, 1)$ and the drug well is $Y = (2, 1, 0)$, so the true shift is $Y - W = (1, 0, -1)$. A prediction $\hat{Y} = (1.5, 1, 0.5)$ has shift $(0.5, 0, -0.5)$: right direction, half the size. Its *Pearson-delta* (correlation of predicted and observed shifts across genes) is $1.0$, and its mean squared error $\frac{1}{3} \sum_g (\hat{Y}_g - Y_g)^2 = 0.167$ records the missing magnitude. A model that predicts only what every drug does on this plate would also correlate with *other* drugs; $\mathrm{gap}_w$ subtracts that correlation, so it keeps only the drug-specific part. A *95% bootstrap interval* is the middle 95% of the metric over 2,000 re-draws of the drugs with replacement.

5142

#### 5143 W.1 Glossary and names

5144 The glossary gives plain meanings; the key of App. P.1 defines every code exactly (Tables S49–S53).

**Table S80: Glossary.** Plain meanings and where each term is defined. Exact definitions of the codes: App. P.1.

| Term | Plain meaning | Here |
| --- | --- | --- |
| pseudobulk | average profile of one cell line in one well | $Y_r$, Eq. (S1) |
| latent state | 50 numbers per cell in a fixed linear basis | $z = Q^\top(\tilde{x} - B_l)$ |
| drift / noise | average push / random jitter of a cell's state | $s_r + f_\theta$ / $\sigma(1-t)\,\mathrm{d}B$ |
| confounder | common cause of the treatment assignment and the outcome; here the plate, which fixes the drug by design and shifts its wells. Adjusting for its unmeasured state $c_u$ would block the back-door path $d \leftarrow$ plate $\rightarrow c_u \rightarrow Y$ and is sufficient for adjustment up to position effects (P0) | plate; its effect $c_u$ ($U$) |
| proxy | a measurement that reflects the plate state $c_u$ | $W$ (DMSO), $Z$ (other drugs) |
| bridge | rule converting the control reading into the drug-well prediction | $h_\theta(W, d)$ |
| bridge coefficient | share of the plate deviation that reaches a drug well | $\Gamma$ |
| identify / denoise | estimate how the plate transfers / estimate the plate state behind a noisy control reading | Thm. S4 / Prop. S1 |
| direction / length | the angle of a predicted plate difference to the truth / how far it goes; shrinking changes only the length | cosine; oracle-length floor $1 - \cos^2$, Prop. S6 |
| fusion | precision-weighted average of two estimates with independent errors | Prop. S6(ii) |
| reliability | share of the control reading's spread that is plate signal, not noise | $R$, $\Sigma_c(\Sigma_c + \Sigma_u)^{-1}$ |
| score | gradient of the log density of the noisy readings; Tweedie turns it into a denoiser | Eq. (S16) |
| record names | V5 = our model; V6 = separable variant (on the NPS skeleton); V6$^*$ = the shallow separable variant chosen for the test; V5k = our model on a skeleton read from a file (inner split: the cross-fitted Kronecker prediction with the linear bridge; unseen drugs: kernel ridge on drug views with the neural-bridge plate term; V5k_kron: the Kronecker posterior); NPS = neural proximal bridge; E1 = plate-pair test; E1.f = its frozen test on 8 new plates; E1.g = fusion; tw_lin = the identify-then-denoise family (tw_lin:lin:P is identify-then-denoise itself); R1–R12 = exploratory optimiser and length runs (no R11; R10 not reported), R7 = our model with the cosine schedule and 25k steps; S1–S4 = V5+ runs of Addendum P.6 (App. V). Every code: Tables S49–S53 | pre-registration file; App. P.1 |
| Kronecker model | a regression that predicts a (drug, line) shift from similar drugs and similar lines; its drug part drops what every drug shares within a line | $K_{\mathrm{drug}} \otimes K_{\mathrm{line}}$; Table S50 |
| kernel ridge on drug views | predicts an unseen drug's effect from the training drugs, weighted by how similar their structure, targets and mechanism are | $\hat{a}_d$; Table S50 |
| noise ceiling | the error a perfect correction keeps because the truth is noisy; it counts cell sampling only, so it is a lower bound | Table S51 |
| MMD / energy distance | distances between two clouds of cells | $\mathcal{L}_T$, $\mathcal{L}_0$ |
| full prediction / drug-specific component | the whole predicted shift / what is not shared with other drugs on the plate | $r_{\mathrm{line}}$, MSE / $\mathrm{gap}_w$ |
| sealed | data no fit or statistic may use until the configuration is frozen | test groups; validation since 2026-10-21; every look: Table S76 |

The main paper renamed several estimators and data sets. Table S81 gives each name of the main paper and of App. A with the names that Part I and the registered runs use for the same object.

**Table S81: Names used by the main paper, by Part I and by the registered runs.** —: no symbol. Exact definitions: App. P.1.

| Main paper, App. A | Part I, App. J to App. V, registered runs | Symbol |
| --- | --- | --- |
| transfer | bridge coefficient, bridge | $\Gamma$ |
| DMSO reading | DMSO proxy | $W_u, w_u$ |
| subtraction | DMSO subtraction, DMSO | $\Delta w$ |
| identify only | linear bridge $\hat{\Gamma}$ (2SLS) applied to the raw DMSO proxy | $\hat{\Gamma}\Delta w$ |
| denoise only | Wiener filter with $\Gamma = I$ | $\hat{c}_a - \hat{c}_b$ |
| identify-then-denoise | Identify, then denoise; the Wiener filter or Wiener estimator (Apps. J and V); tw_lin | $\hat{g}_a - \hat{g}_b$ |
| fitted scalar | supervised scalar, $\hat{\kappa}\times$DMSO | $\hat{\kappa}\Delta w$ |
| target-free scalar | $\hat{\rho}\hat{R}_{\mathrm{well}}\times$DMSO, the scalar with the reliability from split wells | $\hat{\rho}_{\mathrm{tr}}\hat{R}_{\mathrm{well}}\Delta w$ |
| other-drug median | median of the plate’s other drug wells, sample-based plate normalisation | $Z_a - Z_b$ |
| truth that needs no correction model | proxy-free truth | $D_i$ |
| new plates | fresh plates, plates outside the development bench (Addendum E1.f) | — |
| development pairs and plates | the development bench, the comparison bench (Addendum E1) | — |
| selection pairs and plates | main-text name of the development pairs and plates (supplement): where the corrections were tried and identify-then-denoise was picked | — |
| development-validation rows | validation rows, held-out Tahoe rows | — |
| linear skeleton | linear proximal bridge; “linear skeleton (plate-level bridge)” in App. A | $s_r$ |
| Kronecker model | proximal Kronecker model (kron_full with its plate term) | $K_{\mathrm{drug}} \otimes K_{\mathrm{line}}$ |
| Kronecker drug part, drug part | proximal Kronecker model, drug part (kron_drugpart) | — |
| kernel ridge on drug views | kernel-ridge drug regression (krr) | $\hat{a}_d$ |
| drug-free shift per unit | drug-free offset of the unit, unit offset (V5_krr_uo when it is in the skeleton) | $o_u$ |
| dynamics model | P-TH-OOD, the V5k arm on the unseen-drug folds | — |
| kernel moment on the instrument | kernel proximal moment loss | $\mathcal{L}_m$ |
| neural bridge | neural proximal bridge (NPS) | $c_\phi(u)$ |
| our model; separable variant | V5; V6, V6$^*$ (App. Table S49) | drift $s_r + f_\theta$; $s_r + f_0 + f_1$ |

### X Provenance of Every Number

This appendix answers where each number of the main paper and of this supplement comes from (main paper, Contributions: a traceable protocol). Traceability is not correctness (main paper, Sec. 6): the chain below shows which stored file a number is read from, not that the code that wrote the file is right. What “auditable” means here, and what it does not guarantee, is stated in Sec. Ext. 7 (*What this audit does not guarantee*).

**No result is typed.** Every result in the main paper and in this supplement is printed by a LaTeX macro, a lookup or a table or figure that code wrote; the sources type no result, apart from the exploratory shape check of App. T.3, whose numbers are copied from stored result files and allowlisted one by one with their source. The chain has four steps. (1) A run of the release repository writes its resolved `config.yaml`, a `metrics.csv` that it appends to while it runs, its score files (the JSON files of the earlier pipelines, same schema) and a `final.json` when it finishes; one release sweep re-ran every ported pipeline on CPU, each under a stable group name (`e1`, `e1f`, `b1_10`, `adagrasib`, …). In `metrics.csv` the column `split` names the role of a row inside the experiment, not the data split: `split=test` marks the experiment’s held-out evaluation rows (for example the plate pairs of E1.f), which all belong to the training groups; no release run reads a sealed validation or test row. A lookup key such as `test_n_clusters/...` of group `e1f` therefore starts with `test_` although its rows are training rows. (2) A collect step reads every run directory and writes a summary directory: one row per run, per-group tables, and for each group a file of `\res{group}{key}` lookups of its metrics and `\cfg{group}{key}` lookups of its `config.yaml` (the scalar settings that agree across the group’s completed runs). (3) The release build resolves every input file of the paper’s tables, figures and macros to the single completed run of its release group (**reproduced**), to a ledger import (*ledger*) or, for the analyses added later, to a post hoc script output (*post hoc*; below), and writes the macro files, tables, figures and Table S82. (4) The text cites these macros, generated tables and lookups; groups named `ledger_*` are ledger imports, all others are release groups. Further kinds of input sit beside the runs of the release sweep. *Revision runs*: the identification diagnostics (the plate-clustered test of $\Gamma = I$ and Table S41) come from later runs of the same repository (groups `rv2_identification` and `rv3_identification`), each the single completed run of its group, resolved like every release group (**reproduced**). *Post hoc script outputs*: the analyses added after the release build (among them identification versus shrinkage, Table S2, and the plate-level readings of the headline contrasts; the drug-placement check and the class-excluded instrument, App. M; the noise variants, App. T; the inputs of Fig. S3; the second-screen replication, its post hoc checks and the prospective test, App. O) are scripts that write a summary file into a summary directory, not release runs: they have no `config.yaml` or `metrics.csv`, and the text gives each result’s tier (post hoc, except the pre-registered replication and the pre-registered prospective test of App. O). Each such script stores, next to its output, its own sha256, its settings frozen before any outcome and the sha256 of every file it read; the macro files built from these outputs carry the same source comments as the release macro files, and Table S82 lists every output with its sha256 (part *post hoc*).

**The lineage of a macro.** Every JSON or YAML object that the build reads is wrapped so that each key or index it accesses is logged with its full path (a leaf, a sub-tree, an enumeration of keys, or a whole markdown file read as text). A macro is assigned exactly the paths read while its value was computed. Its line in the macro file carries them as a comment, % <group or ledger run>:<file>:<path>, ..., with files separated by semicolons and paths compressed without loss (e.g. `folds.{0..4}.R_well`); in the comment only, a long scan of keys is abbreviated. `generated/lineage.csv` holds one row per macro and input file with every key path, the run and the status (reproduced or ledger). The paths include the keys a lookup scanned before it found its value, so the lineage of a macro is a superset of the values it uses. The build fails if a macro has no traced read or a duplicate definition; macros of runs without a final score (R10 was never re-scored, P.7 never run) are marked pending and are not cited. For the macro files written after the release build (the revision and post hoc macro files) the key paths are those that the generating script writes in each macro’s comment (trace *declared*), not paths logged by the read wrapper. A build check fails if a source named in the comment of any macro file that the paper inputs has no row in Table S82 or in the lineage file, or if a listed file’s sha256 no longer matches the file.

**Ledger imports.** Results that the release repository cannot re-run on CPU are imported as *ledger runs*: the sealed validation look and the one test look (no code here may score those rows), the neural models and published baselines trained on GPUs, the external benchmarks with their own environments, the causal identification of App. N (a separate environment), the leaves of analyses whose code was not ported (the neural bridge, the kernel and network denoisers, the residual and one-dimensional score networks of E1.n, the Kronecker model, the linear pilot), and the seal record of the validation rows, which lists every scoring made before the seal (only its counts are printed, Table S76). A ledger run does not copy the earlier score file. Its directory holds the import record (`meta.json`: the file’s original path in the earlier code base and its sha256), the file’s numeric leaves flattened into `metrics.csv` (from which collect writes the lookups of a `ledger_*` group) and a `final.json`. The release build reads a ledger value from the original file after checking its sha256 against the import record, so it needs the earlier code base in place and fails if an imported file has changed. Tables and figures that read ledger imports say so in their caption and carry the mark $^{\mathsf{L}}$.

**The check.** A check script strips comments and non-prose from the LaTeX sources and fails on every remaining digit that no macro printed, except an allowlist of literals that are not results (plate and dose labels, experiment names, dates, software versions, single digits in formulas, the pre-registered settings and thresholds quoted in App. Q, App. R, App. V and App. U, and the feasibility counts quoted from the second-screen addendum in App. O); every entry carries a reason, and an entry that matches nothing fails the check. It scans the generated tables (outside macro definitions) and the text of the generated figures the same way. A number that forms a whole table cell, or a free-standing number in a figure (a tick, a point label, an estimate), is a value the generator printed from its input files. A number in label text (a header, a caption, an annotation such as a count of plates) must be allowlisted, and a label count passes only if it equals the traced macro, `\res` or `\cfg` value that its entry names. Spelled-out numbers are scanned as well: a number word passes only as an allowlisted structural count or name (“two wells per unit”, “two-way additive”); number words that stated results were reworded or replaced by macros. The check also fails on undefined references or citations, on a lookup key that collect did not write, and on unresolved references in the PDF text. Its report lists every allowlisted literal and number word with the entry that allows it.

**Corrections against an earlier release.** The release build reproduces the numbers of an earlier release except where a measured cause makes it differ. (i) The held-out-compound test ($H3'$) now uses the seal-safe rerun on 40 training lines; the earlier run (2026-10-19, before the validation seal) had also scored, as registered, 70 rows of 5 validation lines, which are now sealed (App. V; look ledger, Table S76). (ii) In App. N.3 the remaining share of the DMSO between-well variance is 13% (the earlier release typed a wrongly rounded value), in Table S44 graph $\mathrm{d}_{\mathrm{noR}}$ carries the drug-position dagger, and the replicate-plate layout is now counted from the B1.1 units (1,706/1,706) instead of a typed note; both tables of App. N are now generated. (iii) The supervised fusion network of E1.g is not bit-reproducible (input differences at the level of floating-point rounding move its weights), so its values are printed to two decimals. (iv) Numbers that no stored file holds are dropped: the randomised Ornstein–Uhlenbeck table and the other numerical checks (App. H), a ratio of well-to-well to cell-sampling noise, the Systema illustration with a plate-only prediction, and the group counts of the split, which only an access-restricted split manifest holds and the build does not read (Table S12). The seeds of the GEARS split, listed here earlier, are held by every task file and fixed by Addendum W3.2 (Table S25). (v) Claims were re-read against their numbers: the per-component denoisers are now reported as a small gain (Sec. Ext. 6.3), most development plate pairs are reported as lying on the same-layout plates 6 and 14 (Sec. Ext. 6.2), and a difference whose interval excludes 0 is always called higher or lower. The values that were pending earlier are no longer printed: the run R10 was never re-scored, and the cross-attention variant P.7 was never run.

**Sources of the main-paper figures and tables.** The captions of the main paper name no run; their sources are these. Table 1 and Fig. 1 print no number. Figs. 2, 3 and 5 are drawn by the bar-chart generator, which reads only files the pipeline wrote. Fig. 2 reads the values of Table S35, the noise ceilings of the release groups `e1` and `e1f`, and the post hoc outputs of identification versus shrinkage and of the ratio-of-sums readings (both in summary directory `shrink_split`). Fig. 3 reads the macros of the second-screen replication and of the prospective test. Fig. 5 reads the table of App. Table S9, whose scores are ledger imports[L]. The floats of the extended text, Part I, have these sources. Fig. S2: release groups (the pipeline runs that print the numbers) `e1`, `e1f`, `e1g`, `e1dr` and `e1n`; the neural bridge, the kernel score and the neural score network are ledger imports[L]. Table S3: release groups `b1_1` and `b1_10`. Table S2: a post hoc script output (identification versus shrinkage, summary directory `shrink_split`), with the plate-clustered test of $\Gamma = I$ and the first-stage diagnostics from the revision runs `rv2_identification` and `rv3_identification`; the plate-level readings of the headline contrasts (Sec. Ext. 6.1) are a second post hoc output of the same directory. Table S4: post hoc script outputs of the second-screen replication (summary directory `second_screen`; the batch readings of its caption from `round7_checks`). Table S5: post hoc script outputs of the prospective test (summary directory `prospective`). Table S6: ledger imports[L] of the validation scores. Fig. S3: the generator script of the figure, reading post hoc script outputs of the unseen-drug runs (Table S82, part *post hoc*). App. C: the counts of its step tables come from release runs, lookups and, for the fold, coverage, task and time-course records of the earlier code base, from a post hoc counts-only summary (summary directory `r22_data`) whose script records the sha256 of every record it read and copies counts only (no row, score or target); the absolute scores of Table S15 are read from the ledger import of the one test look[L]. The plate-clustered test of $\Gamma = I$ that the main paper reads in Sec. 5.2, and its $p$-values in App. A.4 and Sec. Ext. 3.1: the revision run `rv2_identification`.

**Artefact map.** For double-blind review the supplement names files by their role and withholds repository names; the few paths it prints (the addenda of App. O and `generated/lineage.csv`) are relative to the repository root. *Pre-registration file*: the dated, append-only file of hypotheses, addenda and decision rules, with separate addendum files for the replicate-plate, new-plate (E1.f) and revision blocks, the second-screen replication and the prospective test with its amendment (App. O). *Split record*: the documentation of every data split (rules, seeds, counts and the salt-twin audit), one section per data set. *Run result files*: one directory per release run, with its resolved `config.yaml`, `metrics.csv`, score files and `final.json`; Table S82 gives each run's identifier. *Task files*: one `task.json` per published-benchmark task (cells, keys, dropped conditions). *Earlier code base* (read only; ledger imports): `plis_v4.py` (V4, V5 and ablations), `plis_v6.py` (V6), `bench_export.py` (simple and linear models), `kron.py` and `kron_skel.py` (Kronecker model and its cross-fitted skeleton), `bench_cpa.py`, `bench_scgen.py` and `bench_state_*.py` (published models), `bench_score.py` (common scorer), `linear_pilot.py`, `linear_followup.py`, `adagrasib_allplate.py` (H1–$H3'$), the external-benchmark scripts (`ext_*.py`), the proximal scripts (neural bridge, E1, E2, unseen-drug folds and scorers, $V6^*$ selection, plate-pair follow-ups, fresh plates, oracle-length floors, fusion), the inner-split and dilution scripts (seeds, ensembles, blends, stacking), the protein-language-model view scripts, `test_score.py` (the one test look) and `test_posthoc_v5.py` (post hoc test contrasts). *Release repository*: the data loaders (development bench, all-plates extract, all-plates training bench, MIX-Seq), the experiments (plate pairs, fresh plates, held-out compound, replicate plates and positions, identification diagnostics, identification versus shrinkage, unseen-drug scoring, predictor runs, second-screen replication and prospective L1000 test), the metrics ($\text{gap}_w$, cluster and wild bootstraps), the table and figure generators, and the build and check scripts that print every number.

In Table S82, “–” in the Run column marks an input that no release run wrote (a post hoc script output or a ledger import), so it has no run identifier. The release tables `tahoe_table.tex`, `w1_table.tex` and `w2_table.tex` appear in the post hoc part because later generators read them again as inputs (the App. A copy of the predictor table and Tables S66 and S67); they are tables of the release build, not outputs of an analysis script.

**Table S82: Provenance of every manuscript input**: the input files named by the source comments of every generated macro file, by the generated tables and by Fig. S3. 169 input files: 45 written by a release run (**reproduced**; group → its single completed run), 80 written directly by a post hoc analysis script (*post hoc*; not a release run: the script records its own sha256 and the sha256 of every file it read next to the output) and 44 imported score files of the earlier code base (*ledger*$^{\text{L}}$; sha256 checked against the import record when read). Group: the release group, the summary directory of a post hoc script, or the ledger run; run: an opaque run identifier (–: not a release run, i.e. a post hoc script output, a record of the earlier code base or a ledger import); sha256: the first hex digits of the file’s hash. A build check fails if a source named in a macro file has no row here.

| Input file | Status | Group | Run | sha256 |
|---|---|---|---|---|
| *Reproduced: written by a release run (45 files)* | | | | |
| `causal_id:empirical_checks.json` | **reproduced** | `t9_checks` | `4275109_0` | `2ec427a7d755` |
| `dyn:b1_1/scores.json` | **reproduced** | `b1_1` | `4275105_0` | `23fbd74f7d18` |
| `dyn:b1_10/scores.json` | **reproduced** | `b1_10` | `4275105_1` | `272d81c7aa87` |
| `plis:adagrasib_allplates.json` | **reproduced** | `adagrasib` | `4275105_5` | `69eaeb16cdea` |
| `plis:proximal/e1.json` | **reproduced** | `e1` | `4275105_2` | `0f6709937cf5` |
| `plis:proximal/e1_ceiling.json` | **reproduced** | `e1_ceiling` | `4275107_2` | `a9f10a72917c` |
| `plis:proximal/e1dr.json` | **reproduced** | `e1dr` | `4275107_0` | `9a2896b8f48b` |
| `plis:proximal/e1f.json` | **reproduced** | `e1f` | `4275105_3` | `dcc413586414` |
| `plis:proximal/e1g.json` | **reproduced** | `e1g` | `4275105_4` | `4c921eda3eeb` |
| `plis:proximal/e1k.json` | **reproduced** | `e1` | `4275105_2` | `c77f0cdb98da` |
| `plis:proximal/e1n.json` | **reproduced** | `e1n` | `4275107_1` | `b1bb1bda621b` |
| `plis:proximal/e1r.json` | **reproduced** | `e1` | `4275105_2` | `2f73aa19e6a6` |
| `plis:proximal/e1t.json` | **reproduced** | `e1` | `4275105_2` | `221970e304b3` |
| `plis:proximal/ood_scores_p3.json` | **reproduced** | `ood_p3` | `4275105_11` | `c58f6d5a819e` |
| `plis:theory_c2/dilution_CB.json` | **reproduced** | `inner_cb` | `4275105_6` | `0d7b65637b57` |
| `plis:theory_c2/dilution_P6.json` | **reproduced** | `inner_p6` | `4275105_7` | `cb4e0085748d` |
| `plis:theory_c2/dilution_P8.json` | **reproduced** | `inner_p8` | `4275105_8` | `37371db07788` |
| `release:adagrasib/adagrasib_allplates.json` | **reproduced** | `adagrasib` | `4275105_5` | `69eaeb16cdea` |
| `release:adagrasib/config.yaml` | **reproduced** | `adagrasib` | `4275105_5` | `2bdbbd18f505` |
| `release:b1_1/config.yaml` | **reproduced** | `b1_1` | `4275105_0` | `ba4aab53be9c` |
| `release:b1_1/scores.json` | **reproduced** | `b1_1` | `4275105_0` | `23fbd74f7d18` |
| `release:b1_10/config.yaml` | **reproduced** | `b1_10` | `4275105_1` | `76d265353dd8` |
| `release:b1_10/scores.json` | **reproduced** | `b1_10` | `4275105_1` | `272d81c7aa87` |
| `release:b1_pos_match/b1_pos_match.json` | **reproduced** | `b1_pos_match` | `4275107_3` | `fb288c2c82ac` |
| `release:e1/config.yaml` | **reproduced** | `e1` | `4275105_2` | `4f60f246e061` |
| `release:e1/e1.json` | **reproduced** | `e1` | `4275105_2` | `0f6709937cf5` |
| `release:e1/e1t.json` | **reproduced** | `e1` | `4275105_2` | `221970e304b3` |
| `release:e1dr/config.yaml` | **reproduced** | `e1dr` | `4275107_0` | `abcd8ca6e142` |
| `release:e1f/config.yaml` | **reproduced** | `e1f` | `4275105_3` | `b575f11f8376` |

| Input file | Status | Group | Run | sha256 |
|---|---|---|---|---|
| release:e1f/e1f.json | **reproduced** | e1f | 4275105_3 | dcc413586414 |
| release:e1g/config.yaml | **reproduced** | e1g | 4275105_4 | b40486dedd24 |
| release:e1n/config.yaml | **reproduced** | e1n | 4275107_1 | 926ed3092bab |
| release:e1n/e1n.json | **reproduced** | e1n | 4275107_1 | b1bb1bda621b |
| release:inner_cb/config.yaml | **reproduced** | inner_cb | 4275105_6 | d1c60b4d1959 |
| release:inner_cb/frozen.json | **reproduced** | inner_cb | 4275105_6 | f5336a23a317 |
| release:inner_p6/dilution_P6.json | **reproduced** | inner_p6 | 4275105_7 | cb4e0085748d |
| release:inner_p8/dilution_P8.json | **reproduced** | inner_p8 | 4275105_8 | 37371db07788 |
| release:ood_p3/frozen.json | **reproduced** | ood_p3 | 4275105_11 | b758364f6f22 |
| release:pred_mixseq/final.json | **reproduced** | pred_mixseq | 4406737_0 | 1ccc418124d2 |
| release:pred_mixseq/final.json | **reproduced** | pred_mixseq | 4406737_30 | 503954fa9bd3 |
| release:rv2_baselines_b110/rv2_baselines_b110.json | **reproduced** | rv2_baselines_b110 | 4288026_1 | 2ff099ccc232 |
| release:rv2_identification/rv2_identification.json | **reproduced** | rv2_identification | 4288302_0 | f4b6d13640f9 |
| release:rv3_identification/rv3_identification.json | **reproduced** | rv3_identification | 4292038_0 | c34948a3382a |
| release:rv_baselines_b11/rv_baselines_b11.json | **reproduced** | rv_baselines_b11 | 4277589_1 | 96dcbca9b1ab |
| release:t9_checks/config.yaml | **reproduced** | t9_checks | 4275109_0 | 0e4df9fc5123 |
| *Post hoc script outputs: written directly by an analysis script, not a release run (80 files)* | | | | |
| file:plis/proximal/ood/folds.json | *post hoc* | plis/proximal/ood | – | 26eb28d658d5 |
| summary:class_excluded_iv/l1000.json | *post hoc* | class_excluded_iv | – | 82fab4ae7ad4 |
| summary:class_excluded_iv/tahoe.json | *post hoc* | class_excluded_iv | – | ac380a10a4d6 |
| summary:figures/pth_ood.json | *post hoc* | figures | – | ec288131f6b9 |
| summary:figures/pth_ood_linegain.json | *post hoc* | figures | – | ef2462fa3d51 |
| summary:figures/pth_ood_static.json | *post hoc* | figures | – | c366f27a7242 |
| summary:figures_ln_lv1/pth_ood.json | *post hoc* | figures_ln_lv1 | – | c053e86060cc |
| summary:figures_ln_lv1/pth_ood_static.json | *post hoc* | figures_ln_lv1 | – | c10bfa964cb1 |
| summary:figures_ln_lv10/pth_ood.json | *post hoc* | figures_ln_lv10 | – | c60666baac8a |
| summary:figures_ln_lv10/pth_ood_static.json | *post hoc* | figures_ln_lv10 | – | 916b383d6912 |
| summary:figures_ln_nd/pth_ood.json | *post hoc* | figures_ln_nd | – | cb021ba8a4f5 |
| summary:figures_ln_nd/pth_ood_static.json | *post hoc* | figures_ln_nd | – | 7372318df8ea |
| summary:figures_ln_ndou/pth_ood.json | *post hoc* | figures_ln_ndou | – | e4ff7bbcdddb |
| summary:figures_ln_ndou/pth_ood_static.json | *post hoc* | figures_ln_ndou | – | 85823820604a |
| summary:figures_ln_nl1/pth_ood.json | *post hoc* | figures_ln_nl1 | – | 116f807d6352 |
| summary:figures_ln_nl1/pth_ood_static.json | *post hoc* | figures_ln_nl1 | – | ff19dee3267a |
| summary:figures_ou/pth_ood.json | *post hoc* | figures_ou | – | 0bbb08a54dcb |
| summary:figures_ou/pth_ood_static.json | *post hoc* | figures_ou | – | d7633afabce4 |

| Input file | Status | Group | Run | sha256 |
|---|---|---|---|---|
| summary:figures_ou_k0p003/pth_ood.json | *post hoc* | figures_ou_k0p003 | – | 9bddded2dc80 |
| summary:figures_ou_k0p003/pth_ood_static.json | *post hoc* | figures_ou_k0p003 | – | 70cfdd6f85a5 |
| summary:figures_ou_k0p01/pth_ood.json | *post hoc* | figures_ou_k0p01 | – | 32d444435afc |
| summary:figures_ou_k0p01/pth_ood_static.json | *post hoc* | figures_ou_k0p01 | – | 2cab54c7d27c |
| summary:figures_ou_k0p03/pth_ood.json | *post hoc* | figures_ou_k0p03 | – | bcfc397abbd0 |
| summary:figures_ou_k0p03/pth_ood_static.json | *post hoc* | figures_ou_k0p03 | – | dae56d990ca6 |
| summary:figures_ou_k0p3/pth_ood.json | *post hoc* | figures_ou_k0p3 | – | 01b247593787 |
| summary:figures_ou_k0p3/pth_ood_static.json | *post hoc* | figures_ou_k0p3 | – | 9ad53370a511 |
| summary:figures_ou_k1/pth_ood.json | *post hoc* | figures_ou_k1 | – | d852a5cceff7 |
| summary:figures_ou_k1/pth_ood_static.json | *post hoc* | figures_ou_k1 | – | a5f627808e89 |
| summary:figures_ou_lofo/pth_ood.json | *post hoc* | figures_ou_lofo | – | 2163f104d0c3 |
| summary:figures_ou_lofo/pth_ood_static.json | *post hoc* | figures_ou_lofo | – | 655fa296d0af |
| summary:kappa_select/kappa_select.json | *post hoc* | kappa_select | – | c6d575c7f8f7 |
| summary:leakage_placement/leakage_placement.json | *post hoc* | leakage_placement | – | b02dbb98099f |
| summary:learned_noise/pmx_noise_compare.json | *post hoc* | learned_noise | – | 9cbf93b9db5c |
| summary:learned_noise/pth_ood_noise_compare.json | *post hoc* | learned_noise | – | 6c71d2ed614f |
| summary:manuscript/ablation_table.tex | *post hoc* | manuscript | – | feeb1d0c4a77 |
| summary:manuscript/b1_table.tex | *post hoc* | manuscript | – | 270e6006b584 |
| summary:manuscript/e1_table.tex | *post hoc* | manuscript | – | 66333a110bac |
| summary:manuscript/inner_table.tex | *post hoc* | manuscript | – | 3e2f644811fa |
| summary:manuscript/pred_table.tex | *post hoc* | manuscript | – | 01620be9425b |
| summary:manuscript/t9_tables.tex | *post hoc* | manuscript | – | 2e95a6ac8f4e |
| summary:manuscript/tahoe_table.tex | *post hoc* | manuscript | – | 13d76e2ef702 |
| summary:manuscript/vc_table.tex | *post hoc* | manuscript | – | 78c9a9a620a7 |
| summary:manuscript/w1_table.tex | *post hoc* | manuscript | – | 6fa1845d362a |
| summary:manuscript/w2_table.tex | *post hoc* | manuscript | – | 302e95c8377a |
| summary:newplate_checks/calib.json | *post hoc* | newplate_checks | – | f7e424d089d6 |
| summary:newplate_checks/newplate_checks.json | *post hoc* | newplate_checks | – | a43c6cf941f1 |
| summary:nu_size/nu_size.json | *post hoc* | nu_size | – | 4a50a3aeaa90 |
| summary:prospective/diagnostics.json | *post hoc* | prospective | – | 69bd0322f0f3 |
| summary:prospective/outcome.json | *post hoc* | prospective | – | 3248c91142b8 |
| summary:quality_weight/qw_report.json | *post hoc* | quality_weight | – | ca26a16bf669 |

| Input file | Status | Group | Run | sha256 |
|---|---|---|---|---|
| summary:r22_data/data_counts.json | *post hoc* | r22_data | – | 17e1e9296823 |
| summary:r22_noise/noise_posthoc.json | *post hoc* | r22_noise | – | c2d6cfa7727d |
| summary:r22_plateext/boot_kappa.json | *post hoc* | r22_plateext | – | 66f6086475d7 |
| summary:r22_plateext/ident_ext.json | *post hoc* | r22_plateext | – | 5f8833d83dcc |
| summary:r22_platemain/posthoc.json | *post hoc* | r22_platemain | – | 8beb2bb34c3d |
| summary:r22_predictor/defs.json | *post hoc* | r22_predictor | – | b62c4bd32ab7 |
| summary:r22_seeds/seeds_paired.json | *post hoc* | r22_seeds | – | 694747a10e58 |
| summary:reliability_bound/reliability_bound.json | *post hoc* | reliability_bound | – | 4830d7bd43fc |
| summary:round7/l1000_t24h.json | *post hoc* | round7 | – | dcffe2e5dd8c |
| summary:round7/l1000_t6h.json | *post hoc* | round7 | – | 194942ed465d |
| summary:round7_checks/l1000_t24h.json | *post hoc* | round7_checks | – | dcffe2e5dd8c |
| summary:round7_checks/l1000_t6h.json | *post hoc* | round7_checks | – | 194942ed465d |
| summary:round7_checks/size.json | *post hoc* | round7_checks | – | b794672d36ec |
| summary:round8/data.json | *post hoc* | round8 | – | 3a07ae6b2e28 |
| summary:round8/holm.json | *post hoc* | round8 | – | d0b20f6155c4 |
| summary:round8/size.json | *post hoc* | round8 | – | 078310a2af03 |
| summary:second_screen/feasibility.json | *post hoc* | second_screen | – | d1759569fd93 |
| summary:second_screen/second_screen_t24h.json | *post hoc* | second_screen | – | 018d3dd3d0b0 |
| summary:second_screen/second_screen_t6h.json | *post hoc* | second_screen | – | 84a48c722604 |
| summary:seeds/seeds_convention.json | *post hoc* | seeds | – | 10ece5ca8d14 |
| summary:seeds/seeds_headline.json | *post hoc* | seeds | – | 6d9b25591ea1 |
| summary:seeds/seeds_inner.json | *post hoc* | seeds | – | a9fa1cc661f6 |
| summary:seeds/seeds_ood.json | *post hoc* | seeds | – | 328a2ae45b30 |
| summary:shrink_split/headline_plate.json | *post hoc* | shrink_split | – | 3d7c3f9d97c0 |
| summary:shrink_split/shrink_split.json | *post hoc* | shrink_split | – | 0f3bfc44341e |
| summary:shrink_split/table_ros.json | *post hoc* | shrink_split | – | ac02132307e7 |
| summary:time_sde/report_main.json | *post hoc* | time_sde | – | 75a72fc736c1 |
| views:bench_linectx/ood_linectx.json | *post hoc* | bench_linectx | – | 043e51b2fcf0 |
| views:bench_qc/ood_views.json | *post hoc* | bench_qc | – | 97d4ae826fb4 |
| views:bench_v1/ood_views.json | *post hoc* | bench_v1 | – | c5872c3938ea |
| *Ledger[L]: imported old score files, sha256-pinned (44 files)* | | | | |
| causal_id:identification.json | *ledger*[L] | ledger_causal_id_identification | – | 43c40f28f1d4 |
| causal_id:identification_table.md | *ledger*[L] | ledger_causal_id_table | – | 38ae1f8e12bd |
| plis:bench/compare.json | *ledger*[L] | ledger_bench_main | – | 0c3e961db9c0 |

| Input file | Status | Group | Run | sha256 |
|---|---|---|---|---|
| plis:bench/compare_cpa_drug_mean.json | *ledger*[L] | ledger_bench_cpa | – | 3c817957ba7d |
| plis:bench/compare_cpa_scgen_state_linear_bridge_ours_drugknow_two_way_drug_mean_zero.json | *ledger*[L] | ledger_bench_pub | – | f1314af6349b |
| plis:bench/compare_kron_cap_R1_drugpart_kron_cap_R1_full_drug_mean.json | *ledger*[L] | ledger_bench_kron | – | a2d5efa1c828 |
| plis:bench/compare_plis_V4_gpu_plis_V4_noskel_gpu_plis_V4_mean_gpu_plis_V4_nobc_gpu_plis_V4_nokmom_gpu_plis_V5_gpu_drug_mean.json | *ledger*[L] | ledger_bench_v4_gpu | – | 2930790c9495 |
| plis:bench/compare_plis_V4_plis_V4_noskel_plis_V4_mean_plis_V4_nobc_plis_V4_nokmom_plis_V4_skel_plis_V5_scgen_state_drug_mean_dk_drugpart.json | *ledger*[L] | ledger_bench_v4 | – | 40d8edb38acc |
| plis:bench/compare_scgen_gpu_drug_mean.json | *ledger*[L] | ledger_bench_scgen_gpu | – | f313e555fceb |
| plis:diag/pair_compare_bench.json | *ledger*[L] | ledger_pair_compare_bench | – | 09a42463e136 |
| plis:drugviews/esm_target_i3.json | *ledger*[L] | ledger_esm_i3 | – | 03f843696b4a |
| plis:drugviews/kron_cap2.json | *ledger*[L] | ledger_kron_cap2 | – | 66692ef25ede |
| plis:drugviews/kron_cap2_refcheck.json | *ledger*[L] | ledger_kron_cap2_refcheck | – | 392ae4b9107d |
| plis:drugviews/kron_skel_inner.json | *ledger*[L] | ledger_kron_skel_inner | – | ac76e4873812 |
| plis:ext/summary.json | *ledger*[L] | ledger_ext_w1w2 | – | 641d22f677ef |
| plis:ext/summary_gears.json | *ledger*[L] | ledger_ext_w3 | – | 2ebf44c0b721 |
| plis:ext/summary_gears.md | *ledger*[L] | ledger_ext_w3_md | – | cd2aef1613dc |
| plis:ext/summary_gears_noself.json | *ledger*[L] | ledger_ext_e5 | – | cef9fbd59c7d |
| plis:ext_cpa_score/summary.json | *ledger*[L] | ledger_ext_w1_cpa | – | b1513c3003db |
| plis:linear_followup.json | *ledger*[L] | ledger_linear_followup | – | 97cad80595d5 |
| plis:linear_pilot.json | *ledger*[L] | ledger_linear_pilot | – | b36dff0f1974 |
| plis:neural_v4_cpu_V4/summary.json | *ledger*[L] | ledger_neural_v4 | – | 67d3e9fbff5a |
| plis:neural_v4_cpu_V4_mean/summary.json | *ledger*[L] | ledger_neural_v4_mean | – | ab81ec1ed8e2 |
| plis:neural_v4_cpu_V4_nobc/summary.json | *ledger*[L] | ledger_neural_v4_nobc | – | 8a85f0a3b975 |
| plis:neural_v4_cpu_V4_nokmom/summary.json | *ledger*[L] | ledger_neural_v4_nokmom | – | cc2691ca7d70 |
| plis:neural_v4_cpu_V4_noskel/summary.json | *ledger*[L] | ledger_neural_v4_noskel | – | 1afdb4d39e78 |
| plis:neural_v4_cpu_V5/summary.json | *ledger*[L] | ledger_neural_v5 | – | 1300508fc9a6 |
| plis:proximal/e1.json | *ledger*[L] | ledger_e1 | – | 7187aa138c95 |
| plis:proximal/e1_ceiling.json | *ledger*[L] | ledger_e1_ceiling | – | 81c13c7f48ee |
| plis:proximal/e1k.json | *ledger*[L] | ledger_e1k | – | b8d211d18e52 |
| plis:proximal/e1n.json | *ledger*[L] | ledger_e1n | – | 1da06e454e55 |

| Input file | Status | Group | Run | sha256 |
|---|---|---|---|---|
| `plis:proximal/e1r.json` | *ledger*[L] | `ledger_e1r` | – | `723c7606f559` |
| `plis:proximal/e1t.json` | *ledger*[L] | `ledger_e1t` | – | `ad67910d7321` |
| `plis:proximal/e2.json` | *ledger*[L] | `ledger_e2` | – | `fb79f0b932c0` |
| `plis:proximal/nps_inner.json` | *ledger*[L] | `ledger_nps_inner` | – | `daa915ef43b5` |
| `plis:proximal/v6star_selection.json` | *ledger*[L] | `ledger_v6star_selection` | – | `977aea5e66f9` |
| `plis:test/test_posthoc_v5.json` | *ledger*[L] | `ledger_test_posthoc_v5` | – | `961765b8eaba` |
| `plis:test/test_scores.json` | *ledger*[L] | `ledger_test_scores` | – | `2128f3687581` |
| `plis:theory_c2/dilution_P.json` | *ledger*[L] | `ledger_dilution_p` | – | `e0160bca5ad9` |
| `plis:theory_c2/dilution_P3.json` | *ledger*[L] | `ledger_dilution_p3` | – | `51a8b551d6de` |
| `plis:theory_c2/dilution_P4.json` | *ledger*[L] | `ledger_dilution_p4` | – | `65a593603f2c` |
| `plis:theory_c2/dilution_P5.json` | *ledger*[L] | `ledger_dilution_p5` | – | `5dd438c7bab6` |
| `plis:validation_seal/ledger_before_seal.json` | *ledger*[L] | `ledger_validation_seal_ledger` | – | `779b4e0a14e1` |
| `plis:vc/vc_scores.json` | *ledger*[L] | `ledger_vc_scores` | – | `7c2071612064` |

#### X.1 Reproducibility checklist

1. **Claims.** Each claim is listed with its evidence and its tier (Table S10; tiers: main paper, Sec. 4); the main paper states where each model scores higher and where it does not in its Table 1 and Secs. 5.4 and 6.
2. **Limitations.** Main paper, Sec. 6 (Limitations); further: App. B.1.
3. **Theory.** Assumptions are stated with each result; what is not proved is said (Sec. Ext. 3.1); proofs in App. I.
4. **Splits, settings and code.** Splits: main paper, Sec. 3; App. C (step by step) and App. D (counts); settings: App. Q; code by role: the artefact map of App. X; every number is generated, apart from the exploratory shape check of App. T.3 (copied from stored result files and allowlisted one by one), and its source file is listed in App. X.
5. **Data and code availability.** Tahoe-100M and all external benchmarks are public. The code and the pre-registration file are in an internal repository, not public at the time of writing; the pre-registration file has no external timestamp.
6. **Statistical uncertainty.** Drug-bootstrap intervals and paired differences with pre-registered decision lines; plate-level readings where stated; Tahoe neural decisions rest on single seeds with hardware replicates (App. S); seeds 2–3 (App. V) and post hoc studies over 5 seeds on the inner split and 4 seeds on the unseen-drug folds (App. R) bound the seed variation; the GEARS benchmarks average over GEARS’ split seeds 1–5 (fixed by Addendum W3.2 and held by every task file; the split is a re-implementation not checked against the `gears` package).
7. **Compute.** CPU and H100 nodes of an academic cluster (App. Q); GPU hours were not logged per run.

Anonymous. Withheld for double-blind review. *Preprint*, 2026.

John Arevalo, Ellen Su, Jessica D. Ewald, Robert van Dijk, Anne E. Carpenter, and Shantanu Singh. Evaluating batch correction methods for image-based cell profiling. *Nature Communications*, 15(1):6516, 2024. doi: 10.1038/s41467-024-50613-5.

Benjamin F. Arnold, Ayse Ercumen, Jade Benjamin-Chung, and John M. Colford, Jr. Negative controls to detect selection bias and measurement bias in epidemiologic studies. *Epidemiology*, 27(5):637–641, 2016. doi: 10.1097/EDE.0000000000000504.

Christoph Bannwarth, Sebastian Ehlert, and Stefan Grimme. GFN2-xTB—an accurate and broadly parametrized self-consistent tight-binding quantum chemical method with multipole electrostatics and density-dependent dispersion contributions. *Journal of Chemical Theory and Computation*, 15(3):1652–1671, 2019. doi: 10.1021/acs.jctc.8b01176.

Elias Bareinboim and Jin Tian. Recovering causal effects from selection bias. In *Proceedings of the AAAI Conference on Artificial Intelligence*, volume 29, 2015. doi: 10.1609/aaai.v29i1.9679.

Elias Bareinboim, Jin Tian, and Judea Pearl. Recovering from selection bias in causal and statistical inference. In *Proceedings of the AAAI Conference on Artificial Intelligence*, volume 28, 2014. doi: 10.1609/aaai.v28i1.9074.

Michael Bereket and Theofanis Karaletsos. Modelling cellular perturbations with the sparse additive mechanism shift variational autoencoder. In *Advances in Neural Information Processing Systems*, 2023.

Christine Brideau, Bert Gunter, Bill Pikounis, and Andy Liaw. Improved statistical methods for hit selection in high-throughput screening. *Journal of Biomolecular Screening*, 8(6):634–647, 2003.

William Brown. Some experimental results in the correlation of mental abilities. *British Journal of Psychology*, 3(3):296–322, 1910.

Steven L. Brunton, Joshua L. Proctor, and J. Nathan Kutz. Discovering governing equations from data by sparse identification of nonlinear dynamical systems. *Proceedings of the National Academy of Sciences*, 113(15):3932–3937, 2016.

Charlotte Bunne, Stefan G. Stark, Gabriele Gut, et al. Learning single-cell perturbation responses using neural optimal transport. *Nature Methods*, 20:1759–1768, 2023.

Juan C. Caicedo, Sam Cooper, Florian Heigwer, Scott Warchal, Peng Qiu, et al. Data-analysis strategies for image-based cell profiling. *Nature Methods*, 14(9):849–863, 2017. doi: 10.1038/nmeth.4397.

A. Colin Cameron, Jonah B. Gelbach, and Douglas L. Miller. Bootstrap-based improvements for inference with clustered errors. *The Review of Economics and Statistics*, 90(3):414–427, 2008.

Junyue Cao, Wei Zhou, Frank Steemers, Cole Trapnell, and Jay Shendure. Sci-fate characterizes the dynamics of gene expression in single cells. *Nature Biotechnology*, 38(8):980–988, 2020. doi: 10.1038/s41587-020-0480-9.

Raymond J. Carroll, David Ruppert, Leonard A. Stefanski, and Ciprian M. Crainiceanu. *Measurement Error in Nonlinear Models: A Modern Perspective*. Chapman & Hall/CRC, Boca Raton, 2nd edition, 2006.

Ricky T. Q. Chen, Yulia Rubanova, Jesse Bettencourt, and David Duvenaud. Neural ordinary differential equations. In *Advances in Neural Information Processing Systems*, 2018.

Victor Chernozhukov, Whitney K. Newey, Víctor Quintas-Martínez, and Vasilis Syrgkanis. RieszNet and ForestRiesz: Automatic debiased machine learning with neural nets and random forests. In *International Conference on Machine Learning (ICML)*, 2022.

Raluca Cobzaru, Roy Welsch, Stan Finkelstein, Kenney Ng, and Zach Shahn. Bias formulas for violations of proximal identification assumptions in a linear structural equation model. *Journal of Causal Inference*, 12(1):20230039, 2024. doi: 10.1515/jci-2023-0039. arXiv:2208.00105.

Steven M. Corsello, Rohith T. Nagari, Ryan D. Spangler, Jordan Rossen, Mustafa Kocak, Jordan G. Bryan, et al. Discovering the anticancer potential of non-oncology drugs by systematic viability profiling. *Nature Cancer*, 1(2):235–248, 2020. doi: 10.1038/s43018-019-0018-6.

John G. Cragg and Stephen G. Donald. Testing identifiability and specification in instrumental variable models. *Econometric Theory*, 9(2):222–240, 1993.

Yifan Cui, Hongming Pu, Xu Shi, Wang Miao, and Eric Tchetgen Tchetgen. Semiparametric proximal causal inference. *Journal of the American Statistical Association*, 119(546):1348–1359, 2024. doi: 10.1080/01621459.2023.2191817. arXiv:2011.08411.

Atray Dixit, Oren Parnas, Biyu Li, et al. Perturb-Seq: Dissecting molecular circuits with scalable single-cell RNA profiling of pooled genetic screens. *Cell*, 167(7):1853–1866.e17, 2016.

Mingze Dong, Bao Wang, Jessica Wei, et al. Causal identification of single-cell experimental perturbation effects with CINEMA-OT. *Nature Methods*, 20:1769–1779, 2023.

Detlef Dürr and Alexander Bach. The Onsager-Machlup function as Lagrangian for the most probable path of a diffusion process. *Communications in Mathematical Physics*, 60:153–170, 1978.

Cynthia Dwork, Vitaly Feldman, Moritz Hardt, Toniann Pitassi, Omer Reingold, and Aaron Roth. The reusable holdout: Preserving validity in adaptive data analysis. *Science*, 349(6248):636–638, 2015. doi: 10.1126/science.aaa9375.

Bradley Efron. Tweedie's formula and selection bias. *Journal of the American Statistical Association*, 106(496):1602–1614, 2011.

Bradley Efron and Carl Morris. Stein's estimation rule and its competitors—an empirical Bayes approach. *Journal of the American Statistical Association*, 68(341):117–130, 1973.

Wayne A. Fuller. *Measurement Error Models*. John Wiley & Sons, New York, 1987.

Johann A. Gagnon-Bartsch and Terence P. Speed. Using control genes to correct for unwanted variation in microarray data. *Biostatistics*, 13(3):539–552, 2012.

Arthur Gretton, Karsten M. Borgwardt, Malte J. Rasch, Bernhard Schölkopf, and Alexander Smola. A kernel two-sample test. *Journal of Machine Learning Research*, 13:723–773, 2012.

Adam L. Haber, Moshe Biton, Noga Rogel, et al. A single-cell survey of the small intestinal epithelium. *Nature*, 551:333–339, 2017.

Tzachi Hagai, Xi Chen, Ricardo J. Miragaia, et al. Gene expression variability across cells and species shapes innate immunity. *Nature*, 563:197–202, 2018.

Tatsunori Hashimoto, David Gifford, and Tommi Jaakkola. Learning population-level diffusions with generative RNNs. In *International Conference on Machine Learning (ICML)*, pages 2417–2426, 2016.

Jerry A. Hausman. Valuation of new goods under perfect and imperfect competition. In Timothy F. Bresnahan and Robert J. Gordon, editors, *The Economics of New Goods*, pages 207–248. University of Chicago Press, 1996.

Miguel A. Hernán, Sonia Hernández-Díaz, and James M. Robins. A structural approach to selection bias. *Epidemiology*, 15(5):615–625, 2004.

Leon Hetzel, Simon Böhm, Niki Kilbertus, Stephan Günnemann, Mohammad Lotfollahi, and Fabian J. Theis. Predicting cellular responses to novel drug perturbations at a single-cell resolution. In *Advances in Neural Information Processing Systems*, pages 26711–26722, 2022.

Sture Holm. A simple sequentially rejective multiple test procedure. *Scandinavian Journal of Statistics*, 6(2):65–70, 1979.

Charles Tapley Hoyt et al. The y0 Python package, version 0.2.11, 2025. Software paper: arXiv:2508.03167.

Aapo Hyvärinen. Estimation of non-normalized statistical models by score matching. *Journal of Machine Learning Research*, 6:695–709, 2005.

W. Evan Johnson, Cheng Li, and Ariel Rabinovic. Adjusting batch effects in microarray expression data using empirical Bayes methods. *Biostatistics*, 8(1):118–127, 2007.

Nathan Kallus, Xiaojie Mao, Masatoshi Uehara, and Zhiheng Zhang. Causal inference under unmeasured confounding with negative controls: A minimax learning approach. *Journal of Machine Learning Research*, 27(209):1–113, 2026. arXiv:2103.14029.

Hyun Min Kang, Meena Subramaniam, Sasha Targ, et al. Multiplexed droplet single-cell RNA-sequencing using natural genetic variation. *Nature Biotechnology*, 36(1):89–94, 2018.

Sayash Kapoor and Arvind Narayanan. Leakage and the reproducibility crisis in machine-learning-based science. *Patterns*, 4(9):100804, 2023. doi: 10.1016/j.patter.2023.100804.

Ilyes Khemakhem, Diederik P. Kingma, Ricardo Pio Monti, and Aapo Hyvärinen. Variational autoencoders and nonlinear ICA: A unifying framework. In *International Conference on Artificial Intelligence and Statistics (AISTATS)*, 2020.

George S. Kimeldorf and Grace Wahba. A correspondence between Bayesian estimation on stochastic processes and smoothing by splines. *The Annals of Mathematical Statistics*, 41(2):495–502, 1970.

Frank Kleibergen and Richard Paap. Generalized reduced rank tests using the singular value decomposition. *Journal of Econometrics*, 133(1):97–126, 2006.

Dominik Klein, Jonas Simon Fleck, Daniil Bobrovskiy, et al. CellFlow enables generative single-cell phenotype modeling with flow matching. *bioRxiv*, 2025.

Joshua R. Klein and Aaron Roodman. Blind analysis in nuclear and particle physics. *Annual Review of Nuclear and Particle Science*, 55:141–163, 2005. doi: 10.1146/annurev.nucl.55.090704.151521.

Manabu Kuroki and Judea Pearl. Measurement bias and effect restoration in causal inference. *Biometrika*, 101(2):423–437, 2014. doi: 10.1093/biomet/ast066.

Jaron J. R. Lee, Rohit Bhattacharya, Razieh Nabi, and Ilya Shpitser. Ananke: A Python package for causal inference using graphical models. *arXiv preprint arXiv:2301.11477*, 2023.

Juho Lee, Yoonho Lee, Jungtaek Kim, Adam Kosiorek, Seungjin Choi, and Yee Whye Teh. Set transformer: A framework for attention-based permutation-invariant neural networks. In *Proceedings of the 36th International Conference on Machine Learning*, volume 97 of *Proceedings of Machine Learning Research*, pages 3744–3753, 2019.

Xuechen Li, Ting-Kam Leonard Wong, Ricky T. Q. Chen, and David Duvenaud. Scalable gradients for stochastic differential equations. In *International Conference on Artificial Intelligence and Statistics (AISTATS)*, pages 3870–3882, 2020.

Zeming Lin, Halil Akin, Roshan Rao, Brian Hie, Zhongkai Zhu, Wenting Lu, et al. Evolutionary-scale prediction of atomic-level protein structure with a language model. *Science*, 379(6637):1123–1130, 2023. doi: 10.1126/science.ade2574.

Mohammad Lotfollahi, F. Alexander Wolf, and Fabian J. Theis. scgen predicts single-cell perturbation responses. *Nature Methods*, 16:715–721, 2019.

Mohammad Lotfollahi, Anna Klimovskaia Susmelj, Carlo De Donno, et al. Predicting cellular responses to complex perturbations in high-throughput screens. *Molecular Systems Biology*, 19(6):e11517, 2023.

Betina K. Lundholt, Kurt M. Scudder, and Len Pagliaro. A simple technique for reducing edge effect in cell-based assays. *Journal of Biomolecular Screening*, 8(5):566–570, 2003. PMID 14567784.

Robert MacCoun and Saul Perlmutter. Blind analysis: Hide results to seek the truth. *Nature*, 526(7572):187–189, 2015. doi: 10.1038/526187a.

James G. MacKinnon and Matthew D. Webb. Wild bootstrap inference for wildly different cluster sizes. *Journal of Applied Econometrics*, 32(2):233–254, 2017. doi: 10.1002/jae.2508.

Nathalie Malo, James A. Hanley, Sonia Cerquozzi, Jerry Pelletier, and Robert Nadon. Statistical practice in high-throughput screening data analysis. *Nature Biotechnology*, 24(2):167–175, 2006.

Afsaneh Mastouri, Yuchen Zhu, Limor Gultchin, Anna Korba, Ricardo Silva, Matt J. Kusner, Arthur Gretton, and Krikamol Muandet. Proximal causal learning with kernels: Two-stage estimation and moment restriction. In *International Conference on Machine Learning (ICML)*, 2021.

James M. McFarland, Brenton R. Paolella, Allison Warren, et al. Multiplexed single-cell transcriptional response profiling to define cancer vulnerabilities and therapeutic mechanism of action. *Nature Communications*, 11:4296, 2020.

Sean P. Meyn and Richard L. Tweedie. Stability of Markovian processes III: Foster-Lyapunov criteria for continuous-time processes. *Advances in Applied Probability*, 25(3):518–548, 1993.

Wang Miao, Zhi Geng, and Eric J. Tchetgen Tchetgen. Identifying causal effects with proxy variables of an unmeasured confounder. *Biometrika*, 105(4):987–993, 2018.

Ramyar Molania, Johann A. Gagnon-Bartsch, Alexander Dobrovic, and Terence P. Speed. A new normalization for Nanostring nCounter gene expression data. *Nucleic Acids Research*, 47(12):6073–6083, 2019. doi: 10.1093/nar/gkz433.

Ramyar Molania, Momeneh Foroutan, Johann A. Gagnon-Bartsch, Luke C. Gandolfo, Aryan Jain, Abhishek Sinha, Gavriel Olshansky, Alexander Dobrovic, Anthony T. Papenfuss, and Terence P. Speed. Removing unwanted variation from large-scale RNA sequencing data with PRPS. *Nature Biotechnology*, 41(1):82–95, 2023. doi: 10.1038/s41587-022-01440-w.

Anne Monks, Yingdong Zhao, Curtis Hose, Hossein Hamed, Julia Krushkal, Jianwen Fang, et al. The NCI transcriptional pharmacodynamics workbench: A tool to examine dynamic expression profiling of therapeutic response in the NCI-60 cell line panel. *Cancer Research*, 78(24):6807–6817, 2018. doi: 10.1158/0008-5472.CAN-18-0989.

John-Patrick Mpindi, Swapnil Potdar, Dmitrii Bychkov, Jani Saarela, Khalid Saeed, Krister Wennerberg, Tero Aittokallio, Päivi Östling, and Olli Kallioniemi. Impact of normalization methods on high-throughput screening data with high hit rates and drug testing with dose-response data. *Bioinformatics*, 31(23):3815–3821, 2015. doi: 10.1093/bioinformatics/btv455.

Krikamol Muandet, Wittawat Jitkrittum, and Jonas Kübler. Kernel conditional moment test via maximum moment restriction. In *Conference on Uncertainty in Artificial Intelligence (UAI)*, volume 124 of *PMLR*, pages 41–50, 2020.

Anna Neufeld, Lucy L. Gao, Joshua Popp, Alexis Battle, and Daniela Witten. Inference after latent variable estimation for single-cell RNA sequencing data. *Biostatistics*, 25(1):270–287, 2024.

Whitney K. Newey and Daniel McFadden. Large sample estimation and hypothesis testing. In *Handbook of Econometrics*, volume 4, chapter 36, pages 2111–2245. Elsevier, 1994. doi: 10.1016/S1573-4412(05)80005-4.

Thomas M. Norman, Max A. Horlbeck, Joseph M. Replogle, et al. Exploring genetic interaction manifolds constructed from rich single-cell phenotypes. *Science*, 365(6455):786–793, 2019.

Brian A. Nosek, Charles R. Ebersole, Alexander C. DeHaven, and David T. Mellor. The preregistration revolution. *Proceedings of the National Academy of Sciences*, 115(11):2600–2606, 2018. doi: 10.1073/pnas.1708274114.

Lars Onsager and Stefan Machlup. Fluctuations and irreversible processes. *Physical Review*, 91(6):1505–1512, 1953.

Stefan Peidli, Tessa D. Green, Ciyue Shen, et al. scperturb: harmonized single-cell perturbation data. *Nature Methods*, 21:531–540, 2024.

Maziar Raissi, Paris Perdikaris, and George E. Karniadakis. Physics-informed neural networks: A deep learning framework for solving forward and inverse problems involving nonlinear partial differential equations. *Journal of Computational Physics*, 378:686–707, 2019.

Inioluwa Deborah Raji, Andrew Smart, Rebecca N. White, Margaret Mitchell, Timnit Gebru, Ben Hutchinson, Jamila Smith-Loud, Daniel Theron, and Parker Barnes. Closing the AI accountability gap: Defining an end-to-end framework for internal algorithmic auditing. In *Proceedings of the 2020 Conference on Fairness, Accountability, and Transparency (FAT*)*, pages 33–44, 2020. doi: 10.1145/3351095.3372873.

Joseph M. Replogle, Reuben A. Saunders, Angela N. Pogson, et al. Mapping information-rich genotype-phenotype landscapes with genome-scale Perturb-seq. *Cell*, 185(14):2559–2575.e28, 2022.

Hannes Risken. *The Fokker–Planck Equation: Methods of Solution and Applications*. Springer, 2nd edition, 1989.

Herbert Robbins. An empirical Bayes approach to statistics. In *Proceedings of the Third Berkeley Symposium on Mathematical Statistics and Probability*, volume 1, pages 157–163. University of California Press, 1956.

George K. Robinson. That BLUP is a good thing: The estimation of random effects. *Statistical Science*, 6(1):15–32, 1991.

David Rogers and Mathew Hahn. Extended-connectivity fingerprints. *Journal of Chemical Information and Modeling*, 50(5):742–754, 2010. doi: 10.1021/ci100050t.

Yusuf Roohani, Kexin Huang, and Jure Leskovec. Predicting transcriptional outcomes of novel multigene perturbations with GEARS. *Nature Biotechnology*, 42:927–935, 2024.

Yusuf H. Roohani, Tony J. Hua, Po-Yuan Tung, Lexi R. Bounds, Feiqiao B. Yu, et al. Virtual cell challenge: Toward a Turing test for the virtual cell. *Cell*, 188(13):3370–3374, 2025. doi: 10.1016/j.cell.2025.06.008.

Eleanor Sanderson and Frank Windmeijer. A weak instrument F-test in linear IV models with multiple endogenous variables. *Journal of Econometrics*, 190(2):212–221, 2016.

Geoffrey Schiebinger, Jian Shu, Marcin Tabaka, et al. Optimal-transport analysis of single-cell gene expression identifies developmental trajectories in reprogramming. *Cell*, 176(4):928–943.e22, 2019.

Yutong Sha, Yuchi Qiu, Peijie Zhou, and Qing Nie. Reconstructing growth and dynamic trajectories from single-cell transcriptomics data. *Nature Machine Intelligence*, 6:25–39, 2024.

Xu Shi, Wang Miao, Jennifer C. Nelson, and Eric J. Tchetgen Tchetgen. Multiply robust causal inference with double-negative control adjustment for categorical unmeasured confounding. *Journal of the Royal Statistical Society: Series B (Statistical Methodology)*, 82(2):521–540, 2020. PMID 33376449.

Yuyang Shi, Valentin De Bortoli, Andrew Campbell, and Arnaud Doucet. Diffusion Schrödinger bridge matching. In *Advances in Neural Information Processing Systems*, pages 62183–62223, 2023.

Ilya Shpitser and Judea Pearl. Identification of joint interventional distributions in recursive semi-Markovian causal models. In *Proceedings of the Twenty-First National Conference on Artificial Intelligence (AAAI-06)*, pages 1219–1226, 2006.

Ilya Shpitser, Zach Wood-Doughty, and Eric J. Tchetgen Tchetgen. The proximal ID algorithm. *Journal of Machine Learning Research*, 24(188):1–46, 2023. arXiv:2108.06818.

Yang Song, Jascha Sohl-Dickstein, Diederik P. Kingma, Abhishek Kumar, Stefano Ermon, and Ben Poole. Score-based generative modeling through stochastic differential equations. In *International Conference on Learning Representations (ICLR)*, 2021.

Charles Spearman. Correlation calculated from faulty data. *British Journal of Psychology*, 3(3):271–295, 1910.

Sanjay R. Srivatsan, José L. McFaline-Figueroa, Vijay Ramani, et al. Massively multiplex chemical transcriptomics at single-cell resolution. *Science*, 367(6473):45–51, 2020.

Aravind Subramanian, Rajiv Narayan, Steven M. Corsello, David D. Peck, Ted E. Natoli, Xiaodong Lu, Joshua Gould, John F. Davis, Andrew A. Tubelli, Jacob K. Asiedu, et al. A next generation connectivity map: L1000 platform and the first 1,000,000 profiles. *Cell*, 171(6):1437–1452.e17, 2017. doi: 10.1016/j.cell.2017.10.049.

Gábor J. Székely and Maria L. Rizzo. Energy statistics: A class of statistics based on distances. *Journal of Statistical Planning and Inference*, 143(8):1249–1272, 2013.

Eric J. Tchetgen Tchetgen, Andrew Ying, Yifan Cui, Xu Shi, and Wang Miao. An introduction to proximal causal inference. *Statistical Science*, 39(3):375–390, 2024. arXiv:2009.10982.

Jin Tian and Judea Pearl. A general identification condition for causal effects. In *Proceedings of the Eighteenth National Conference on Artificial Intelligence (AAAI-02)*, pages 567–573, 2002.

Alexander Tong, Nikolay Malkin, Kilian Fatras, et al. Simulation-free Schrödinger bridges via score and flow matching. In *International Conference on Artificial Intelligence and Statistics (AISTATS)*, pages 1279–1287, 2024.

Aviad Tsherniak, Francisca Vazquez, Phil G. Montgomery, Barbara A. Weir, Gregory Kryukov, Glenn S. Cowley, et al. Defining a cancer dependency map. *Cell*, 170(3):564–576.e16, 2017. doi: 10.1016/j.cell.2017.06.010.

Ramon Viñas Torné, Maciej Wiatrak, Zoe Piran, Shuyang Fan, Liangze Jiang, Sarah A. Teichmann, Mor Nitzan, and Maria Brbić. Systema: a framework for evaluating genetic perturbation response prediction beyond systematic variation. *Nature Biotechnology*, 44(6):1050–1059, 2026. doi: 10.1038/s41587-025-02777-8.

Pascal Vincent. A connection between score matching and denoising autoencoders. *Neural Computation*, 23(7):1661–1674, 2011.

Matthew D. Webb. Reworking wild bootstrap-based inference for clustered errors. *Canadian Journal of Economics*, 56(3):839–858, 2023. doi: 10.1111/caje.12661.

Caleb Weinreb, Samuel Wolock, Betsabeh K. Tusi, Merav Socolovsky, and Allon M. Klein. Fundamental limits on dynamic inference from single-cell snapshots. *Proceedings of the National Academy of Sciences*, 115(10):E2467–E2476, 2018.

Yan Wu, Esther Wershof, Sebastian M. Schmon, et al. PerturBench: Benchmarking machine learning models for cellular perturbation analysis. In *Advances in Neural Information Processing Systems*, volume 38, pages 106937–106977, 2025. doi: 10.52202/085713-3225. arXiv:2408.10609.

Feng Xie, Zhengming Chen, Shanshan Luo, Wang Miao, Ruichu Cai, and Zhi Geng. Automating the selection of proxy variables of unmeasured confounders. In *Proceedings of the 41st International Conference on Machine Learning*, volume 235 of *Proceedings of Machine Learning Research*, pages 54430–54459, 2024. arXiv:2405.16130.

Liyuan Xu, Heishiro Kanagawa, and Arthur Gretton. Deep proxy causal learning and its application to confounded bandit policy evaluation. In *Advances in Neural Information Processing Systems*, 2021.

Wanjuan Yang, Jorge Soares, Patricia Greninger, Elena J. Edelman, Howard Lightfoot, Simon Forbes, et al. Genomics of drug sensitivity in cancer (GDSC): a resource for therapeutic biomarker discovery in cancer cells. *Nucleic Acids Research*, 41(D1):D955–D961, 2013. doi: 10.1093/nar/gks1111.

Grace Hui Ting Yeo, Sachit D. Saksena, and David K. Gifford. Generative modeling of single-cell time series with PRESCIENT enables prediction of cell trajectories with interventions. *Nature Communications*, 12:3222, 2021.

Barbara Zdrazil, Eloy Felix, Fiona Hunter, Emma J. Manners, James Blackshaw, Sybilla Corbett, et al. The ChEMBL database in 2023: a drug discovery platform spanning multiple bioactivity data types and time periods. *Nucleic Acids Research*, 52(D1):D1180–D1192, 2024. doi: 10.1093/nar/gkad1004.

Jesse Zhang, Airol A. Ubas, Richard de Borja, Valentine Svensson, Nicole Thomas, Neha Thakar, Ian Lai, Aidan Winters, Umair Khan, Matthew G. Jones, et al. Tahoe-100m: A giga-scale single-cell perturbation atlas for context-dependent gene function and cellular modeling. *bioRxiv*, 2025. doi: 10.1101/2025.02.20.639398.

Rui Zhang, Masaaki Imaizumi, Bernhard Schölkopf, and Krikamol Muandet. Instrumental variable regression via kernel maximum moment loss. *Journal of Causal Inference*, 11(1), 2023. arXiv:2010.07684.

Gengmo Zhou, Zhifeng Gao, Qiankun Ding, Hang Zheng, Hongteng Xu, Zhewei Wei, Linfeng Zhang, and Guolin Ke. Uni-mol: A universal 3D molecular representation learning framework. In *International Conference on Learning Representations (ICLR)*, 2023.
